# Structure-Activity Relationships of ERDRP-0519 Analogues as Inhibitors of Nipah Virus

**DOI:** 10.64898/2026.12.08.771685

**Authors:** David Foley, Bernadett Pályi, Zoltán Kis, Dániel Déri, James Lumley, Rushith Kumar Anumula, Ramachandram Bingi, Malireddy Arjuna Reddy, Narender Mendu, Junnan Lu, Peng Qiu, Xiaoben Pan, Edward Littler, Richard Angell

**Affiliations:** Collaborative Community Against Coronavirus CIC, 16th Floor, 1 Westfield Avenue, London, E20 1HZ, United Kingdom; National Biosafety Laboratory, National Institute of Public Health, Budapest, Hungary; Semmelweis University, Institute of Medical Microbiology, Budapest, Hungary; European Research Infrastructure on Highly Pathogenic Agents (ERINHA-AISBL), Brussels, Belgium; Sai Life Sciences Limited, DS-7, IKP Knowledge Park, Genome Valley, Turkapally Village, Hyderabad, Telangana, 500078, India; Department of Disease Biology, Global Health Drug Discovery Institute, Beijing, China

## Abstract

Nipah virus (NiV) is a highly pathogenic henipavirus with substantial epidemic potential and no approved small-molecule therapy. ERDRP-0519, a non-nucleoside inhibitor originally developed against measles virus (MeV) polymerase, has been proposed as a tractable starting point for NiV antiviral discovery. Still, its translation from MeV to NiV remains poorly understood. We describe the synthesis and biological evaluation of more than 80 ERDRP-0519 analogues against live NiV-Malaysia strain (NiV-M), along with complementary computational analyses to rationalise the observed structure–activity relationships. ERDRP-0519 showed markedly reduced NiV activity compared with its reported MeV potency. Extensive optimisation efforts suggested stringent SAR requirements and limited opportunities for potency improvement, with the morpholine-containing piperidine scaffold and trifluoropyrazole group particularly important for activity. The most active compound identified, compound (**42**), achieved sub-10 µM antiviral activity with a moderate *in vitro* DMPK profile. Computational modelling suggests that ERDRP-0519 stabilises an inactive GDN-loop conformation more effectively in MeV polymerase than in NiV polymerase, where altered aromatic interactions and increased local flexibility may reduce functional inhibition despite apparent binding. These findings define the first broad SAR of ERDRP-0519 analogues against NiV, highlight the challenges of translating morbillivirus polymerase inhibitors to henipaviruses, and provide a framework for future structure-guided optimisation of NiV antivirals.

## Introduction

Nipah virus (NiV), a member of the Henipavirus genus within the Paramyxoviridae family, is a highly pathogenic zoonotic virus with a case fatality rate ranging from 40% to 75%.^1,2^ Since its emergence in Malaysia in 1999,^3^ NiV has caused recurrent outbreaks in South and Southeast Asia, with evidence of human-to-human transmission and a broad host range that includes bats, pigs, and humans.^2,4^ The World Health Organization has classified NiV as a priority pathogen due to its epidemic potential and lack of approved therapeutics or vaccines.^2^

Despite its high lethality and pandemic risk, the antiviral pipeline for NiV remains severely underdeveloped. A limited number of small-molecule inhibitors have been reported, with ribavirin being used as a postexposure prophylaxis agent during the 2018 outbreak in Kerala, India^5^ and remdesivir and favipiravir showing some protective effects in animal models.^6,7^ These compounds all have notable limitations for any potential clinical use, including high toxicity, limited oral bioavailability and low CNS penetration.

ERDRP-0519, a non-nucleoside inhibitor originally developed against measles virus (MeV)^8–11^ and with evidence of protective effects in non-human primates against MeV,^12^ has recently gained attention for its potential cross-reactivity with NiV polymerase. Structural studies showed that ERDRP-0519 binds a conserved allosteric pocket in the RdRp domain of both MeV and NiV, inducing conformational changes that disrupt RNA synthesis.^13^ Notably, the compound exhibits similar dissociation constants (K_D_) for MeV and NiV RdRp.^13^ Assays for the NiV RdRp complex have also been recently reported, a development that could rapidly accelerate the discovery of NiV anti-virals.^14^ Recently, ERDRP-0519 was shown to be significantly less potent at inhibition of NiV in live-virus assays (a finding we independently confirmed), and structural studies highlighted key differences ERDRP-0519 binding to NiV and MeV polymerase, identifying a vector for potency improvements against NiV.^15^ However, the SAR presented in this paper was limited to just two novel compounds.

We present our SAR of a series of ERDRP-0519 related compounds against NiV-M. These data were generated before the recent publications^13–15^ and shed light on the translatability of these models (both structural and high-throughput assays) to NiV drug discovery. Our results demonstrate that despite its potent MeV activity, ERDRP-0519 is substantially less effective at inhibiting NiV and optimisation of this promising start point has proven challenging. There remains no “human ready” small molecule therapy with potential to treat a NiV pandemic.

## Results and Discussion

### ERDRP-0519 is significantly less active against NiV than MeV *in vitro*

The synthesis of ERDRP-0519 (**1**) was accomplished using a similar method to that previously described (**Scheme 1**)^11^

**Scheme 1.**
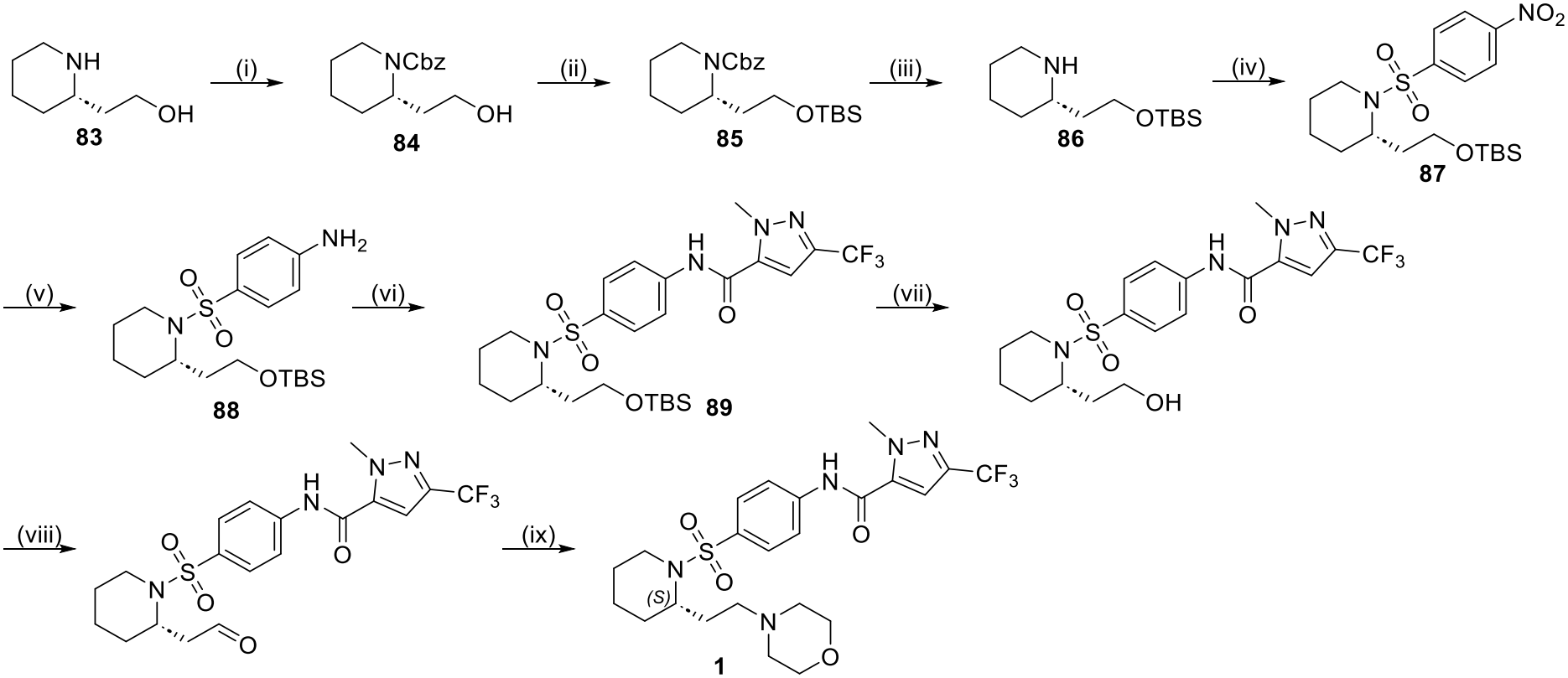
(i) NaHCO₃, Cbz-Cl, H₂O/acetone (1:1), 0 °C to RT, 16 h; (ii) Imidazole, TBS-Cl, DMF, 0 °C to RT, 16 h,(iii) H₂ (50 psi), 10% Pd/C, EtOH, RT, 16 h (iv) DIPEA, 4-nitrobenzenesulfonyl chloride, DCM, 0 °C to RT, 16 h,(v) H₂ (40–50 psi), 10% Pd/C, EtOH, RT, 16 h (vi) **82**, pyridine, POCl₃, 0 °C to RT, 16 h (vii) TBAF, THF, 0 °C to RT, 4 h (viii) Oxalyl chloride, DMSO, DCM, −78 °C, then Et₃N, RT (ix) Morpholine, NaBH(OAc)₃, DCM, 0 °C to RT, 16 h.

We tested ERDRP-0519 against the Malaysia (NiV-M) strain of NiV and determined an IC_50_ value of 16.1 µM (**Figure 1**). This contrasts sharply with its reported < 0.3 µM activity against various strains of MeV and agrees with recent reports.^15,16^ Vero cells were used for both the reported MeV and our NiV testing, mitigating permeability issues as a cause of the reduced activity. The reported K_D_ and binding mode of the compound were very similar for both viruses,^13,15^ suggesting that a more complex effect was driving the observed drop-off in NiV activity.

**Figure 1.**
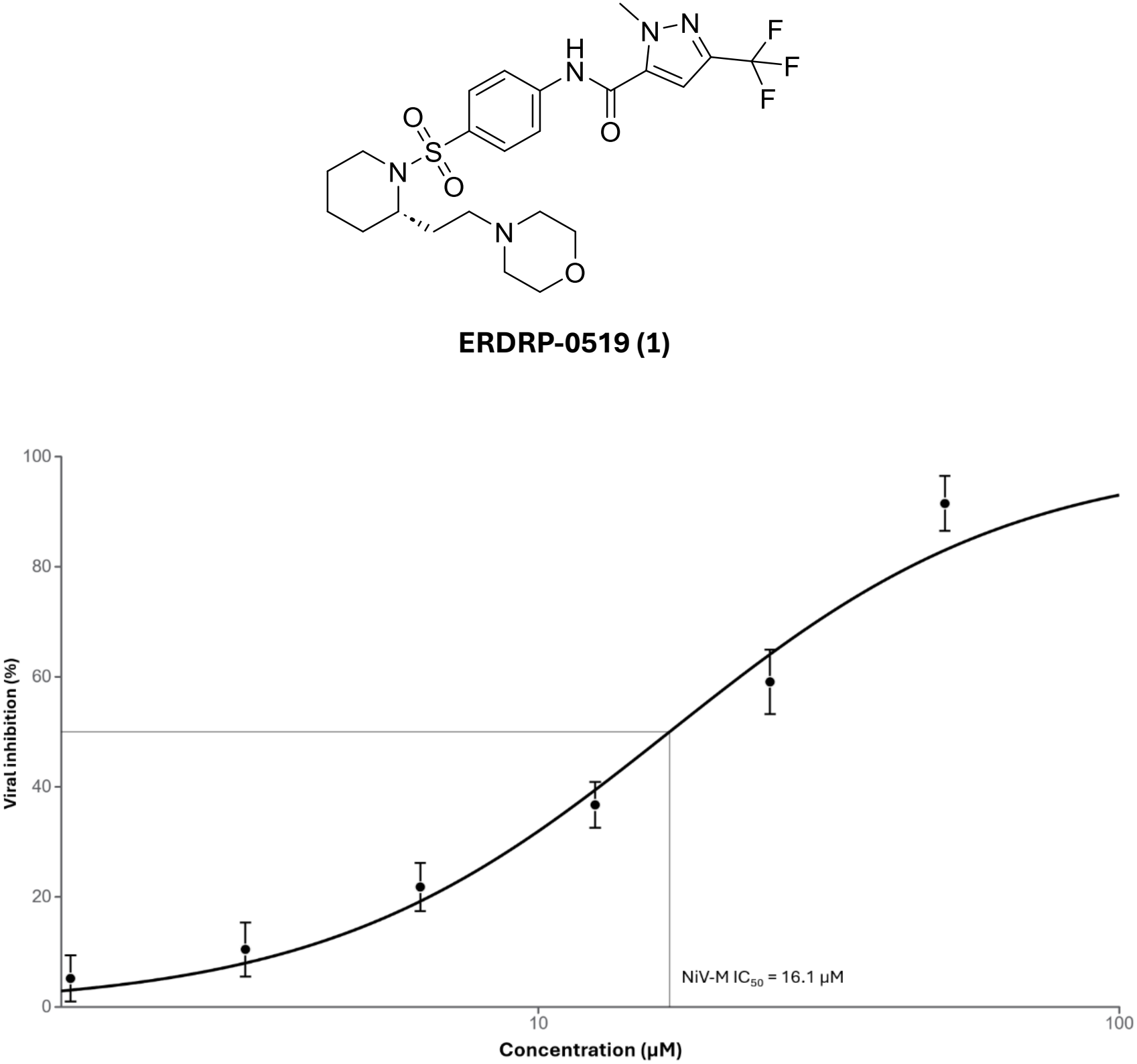
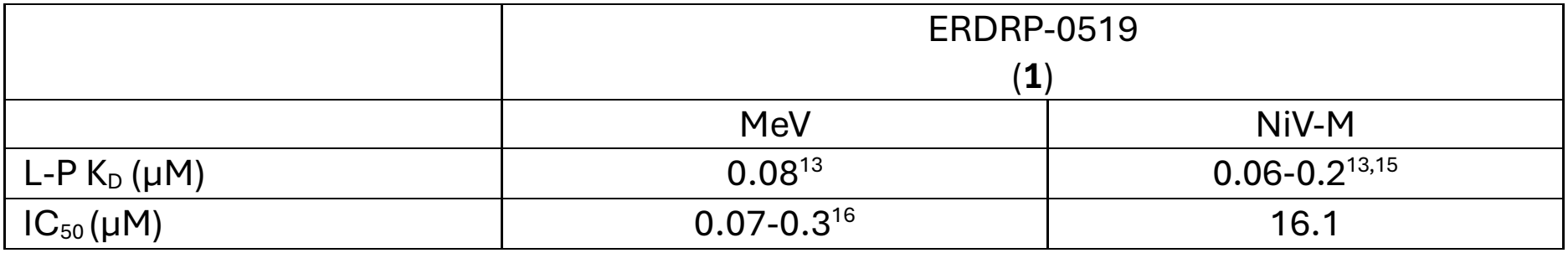
ERDRP-0519 (**1**) shows reduced potency against NiV compared to its reported MeV activity. Fitted curves and IC_50_ values were generated using CDD Vault from mean inhibition ± SEM from 5 biological replicates.

At the time of our campaign the aforementioned structural and binding information and *in vitro* assays were unpublished, and we speculated ERDRP-0519 binding to NiV may be suboptimal. We embarked upon a comprehensive campaign to explore SAR at all key positions of the scaffold in an effort to improve live virus activity.

### Extensive SAR efforts around ERDRP-0519 failed to substantially improve NiV anti-viral activity

We synthesised and tested over 80 compounds based upon the ERDRP-0519 scaffold against NiV-M. The high containment required for the handling of NiV limited the vast majority of our data to single point inhibition at 20 µM, typically in technical triplicate but usually with only a single biological replicate. Single-point testing correlated well with dose-response, with compounds showing >30% inhibition typically generating measurable dose-response curves from a top concentration of 50 µM, again typically with a single biological replicate in technical triplicate. All viral assays were accompanied with parallel assessments of cytotoxicity (percent viability or CC_50_ respectively; see **Supplementary Table 1**). Despite these necessary limitations in replicates, we believe the general SAR is clear and of benefit to the community, with robust predictive models adding further value for directing future optimisation.

#### SAR at the piperidine position

Recent structural biology publications have highlighted the piperidine C2 position as potentially crucial for optimising NiV potency.^13^ We disclose here the results of extensive SAR work at this key position (**Table 1** and **Table 2**).

**Table 1.** Effect of pendant morphine replacements on NiV anti-viral activity. ^a^Rac = Racemic, * = arbitrarily assigned stereochemistry following separation of racemate. ^b^Data are mean ± standard deviation of single-pont percentage inhibition at 20 µM in technical triplicate with number of biological replicates in brackets. ^c^Data are mean ± standard deviation from dose-response in in technical triplicate with number of biological replicates in brackets.

| **Cmpd No.** | **Chirality<sup>a</sup>** | **R** | **%Inhibition<sup>b</sup>** | **pIC<sub>50</sub><sup>c</sup>** | **pCC<sub>50</sub><sup>c</sup>** |
|---|---|---|---|---|---|
| **2** | Rac | CH<sub>2</sub>CH<sub>2</sub>NHCH<sub>2</sub>CH<sub>2</sub>OH | 21.7 (1) |  |  |
| **3** | (S*) |  | 14.5 (1) |  |  |
| **4** | (R*) |  | 15.7 (1) |  |  |
| **5** | (S*) | CH<sub>2</sub>NMe<sub>2</sub> | 37.4 (1) |  |  |
| **6** | (R*) | CH<sub>2</sub>NMe<sub>2</sub> | 31.7 (1) |  |  |
| **7** | (R) |  | 23.0 (1) |  |  |
| **8** | Rac | CH<sub>2</sub>CH<sub>2</sub>NHMe | -6.9 (1) |  |  |
| **9** | Rac | CH<sub>2</sub>CH<sub>2</sub>NH<sub>2</sub> | 3.3 (1) |  |  |
| **10** | (S*) |  | 20.0 (1) |  |  |
| **11** | (R*) |  | 6.3 (1) |  |  |
| **12** | (R*) |  | 23.9 (1) |  |  |
| **13** | (S*) |  | 30.4 (1) |  |  |
| **14** | (R*) |  | 5.1 (1) |  |  |
| **15** | (S*) | CH<sub>2</sub>CH<sub>2</sub>NMe<sub>2</sub> | 47.5 (1) | 4.8 (1) | < 4.3 (1) |
| **16** | (R*) | CH<sub>2</sub>CH<sub>2</sub>NMe<sub>2</sub> | 13.8 (1) | < 4.3 (1) | 4.3 (1) |
| **17** | (S*) |  | 37.8 (1) | 4.4 (1) | < 4.3 (1) |
| **18** | (R*) |  | 6.3 (1) | < 4.3 (1) | < 4.3 (1) |
| **19** | (S*) | CH<sub>2</sub>CH<sub>2</sub>NHCH<sub>2</sub>CH<sub>2</sub>OMe | 28.4 (1) |  |  |
| **20** | (R*) | CH<sub>2</sub>CH<sub>2</sub>NHCH<sub>2</sub>CH<sub>2</sub>OMe | 16.6 (1) |  |  |
| **21** | (S*) |  | 25.1 (1) |  |  |
| **22** | (R*) |  | 9.6 (1) |  |  |
| **23** | (S*) |  | 44.3 (1) | 4.7 (1) | < 4.3 (1) |
| **24** | (R*) |  | 15.9 (1) | 4.3 (1) | 4.4 (1) |
| **25** | (S) | CH<sub>2</sub>CH<sub>2</sub>OH | 51.8 (1) | 4.8 (1) | < 4.3 (1) |
| **26** | (R) | CH<sub>2</sub>CH<sub>2</sub>OH | 31.6 (1) | 4.7 (1) | 4.7 (1) |
| **27** | (S*) | CH<sub>2</sub>OH | 38.9 (1) | 4.5 (1) | < 4.3 (1) |
| **28** | (R*) | CH<sub>2</sub>OH | 23.0 (1) | < 4.3 (1) | < 4.3 (1) |
| **29** | - | H | 9.5 (1) | < 4.3 (1) | 4.5 (1) |
| **1** | (S) |  | 41.3 ± 12.2 (2) | 4.8 ± 0.3 (5) | < 4.3 (1) |

**Table 2.** Effect of modification to C2 position on NiV anti-viral activity. ^a^* = arbitrarily assigned stereochemistry following separation of racemate. ^b^Data are mean ± standard deviation of single-point percentage inhibition at 20 µM in technical triplicate with number of biological replicates in brackets. ^c^Data are mean ± standard deviation from dose-response in in technical triplicate with number of biological replicates in brackets.

| **Cmpd No.** | **Ring** | **Position** | **Chirality** | **R** | **%Inhibition<sup>a</sup>** | **pIC<sub>50</sub><sup>b</sup>** | **pCC<sub>50</sub><sup>b</sup>** |
|---|---|---|---|---|---|---|---|
| **30** | B | 3 | (S*) | CH<sub>2</sub>CH<sub>2</sub>OH | 32.4 (1) |  |  |
| **31** | B | 3 | (R*) | CH<sub>2</sub>CH<sub>2</sub>OH | 28.8 (1) |  |  |
| **32** | B | 2 | (S*) | CH<sub>2</sub>CH<sub>2</sub>OH | 43.2 (1) | 4.7 (1) | < 4.3 (1) |
| **33** | B | 2 | (R*) | CH<sub>2</sub>CH<sub>2</sub>OH | 31.6 (1) |  |  |
| **34** | B | 2 | (S*) | CH<sub>2</sub>OH | 33.0 (1) |  |  |
| **35** | B | 2 | (R*) | CH<sub>2</sub>OH | 38.2 (1) |  |  |
| **36** | B | 3 | (S) | OH | 20.2 (1) |  |  |
| **37** | B | 3 | (S) | CH<sub>2</sub>OH | 28.1 (1) |  |  |
| **38** | B | 3 | (R) | OH | 9.9 (1) |  |  |
| **39** | B | 3 | (R) | CH<sub>2</sub>OH | 21.6 (1) |  |  |
| **40** | B | NA | NA | H | 3.9 (1) | < 4.3 (1) | 4.5 (1) |
| **41** | A | 3 | (S*) | CH<sub>2</sub>CH<sub>2</sub>OH | 42.7 (1) | 4.8 (1) | < 4.3 (1) |
| **42** | A | 3 | (R*) | CH<sub>2</sub>CH<sub>2</sub>OH | 59.7 (1) | 5.0 ± 0.1 (2) | < 4.3 (1) |
| **43** | A | 3 | (S) | CH<sub>2</sub>OH | 24.5 (1) |  |  |
| **44** | A | 3 | (R) | CH<sub>2</sub>OH | 40.0 (1) |  |  |
| **45** | A | 3 | (S) | OH | 20.3 (1) |  |  |
| **46** | A | 3 | (R) | OH | 41.3 (1) |  |  |
| **29** | A | NA | NA | H | 9.5 (1) | < 4.3 (1) | 4.5 (1) |

Initially, we focussed on the exploration of the SAR around the pendant morpholine of compound **1** (**Table 1**). A general synthesis of compounds **2**-**28** is outlined in **Scheme 2**. Briefly, conditions similar to those used for the synthesis of **1** were employed starting from racemic piperidin-2-ylmethanol or 2-(piperidin-2-yl)ethan-1-ol to afford key intermediates **100** and **107**, which were oxidised *via* a Swern reaction and subsequently underwent a reductive amination with the appropriate amine. Chiral separation resulted in the isolation of both (*R*) and (*S*) isomers with absolute configuration largely unknown. Arbitrarily, we assigned (*S*) stereochemistry to the later eluting isomer, consistent with the elution pattern for defined enantiomers **25** and **26**. Compound **29** was synthesised using a route similar to that reported previously (**Scheme 4**).^9^

**Scheme 2.**
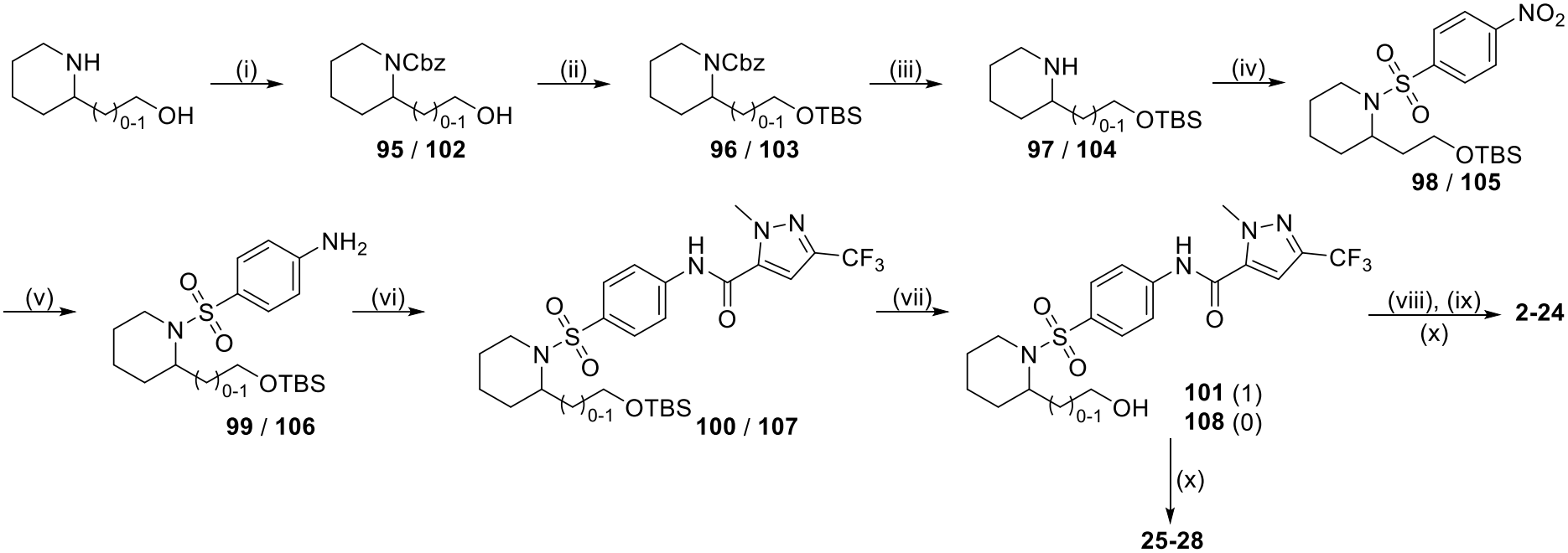
(i) NaHCO₃, Cbz-Cl, H₂O/acetone (1:1), 0 °C to RT, 16 h (ii) Imidazole, TBS-Cl, DMF, 0 °C to RT, 16 h (iii) H₂ (50 psi), 10% Pd/C, EtOH, RT, 16 h (iv) DIPEA, 4-nitrobenzenesulfonyl chloride, DCM, 0 °C to RT, 16 h (v) H₂ (40–50 psi), 10% Pd/C, EtOH, RT, 16 h. (vi) 82, pyridine, POCl₃, 0 °C to RT, 16 h (vii) TBAF, THF, 0 °C to RT, 4 h (viii) Oxalyl chloride, DMSO, DCM, −78 °C, then Et₃N, RT (ix) Amine, NaBH(OAc)₃) or sodium cyanoborohydride (NaBH₃CN) in DCM, 0 °C to RT, 16 h (x) Chiral separation.

Our SAR at this position (**Table 1**) revealed unexpected differences in activity against MeV and NiV. Recent structural studies^13,15^ showed that compound (**1**) adopts a similar binding mode in the NiV and MeV L–P complexes. Its slightly higher binding affinity for the NiV complex was attributed to an additional interaction between the piperidine ring and E799 in the NiV L protein’s fingers subdomain. In both viruses, the compound inhibits RNA synthesis by inducing an inactive GDN-loop conformation and sterically blocking RNA and nucleotide binding. Structural studies also showed that the precursor compound AS-136A (**29**) induces the GDN-out conformation in MeV, but through a different set of interactions and with a different piperidine-ring conformation.^13^ Together, these findings suggest that the pendant morpholine group alters the piperidine-ring conformation and may influence the compound’s ability to induce the GDN-out conformation required for inhibition.

Unlike in MeV, we found that AS-136A (**29**) was completely inactive against NiV, suggesting the conformation of the piperine ring with C2-substituents is critical for NiV activity. This unexpected result was supported also by the synthesis and testing of pyrrolidine analogue **40** (**Table 2**), also known as compound 16677, which was the original hit for ERDP-0519 and was also a potent (IC_50_ = 250 nM) MeV inhibitor.^9^ **40** also showed no activity against NiV-M and indeed was generally cytotoxic at the higher doses (41% viability at 20 µM). These results suggest that protein interactions with the morpholine group are critical in NiV for inducing an inactive conformation of the GDN-loop.

As observed for the MeV SAR, (*S*)-stereochemistry was preferred for NiV activity, with the (*R*) analogue of ERDRP-0519 (**7**) showing approximately half the single point activity at 20 µM. On this basis, we assumed that, where stereoisomers were tested as individual enantiomers of unknown absolute configuration, the more active isomer has (*S*) stereochemistry. The lack of full enantiomer characterisation limits interpretation but overall indicates a strong stereoisomer preference. Truncation of one CH2 group typically resulted in a slight reduction, but not abolition, of activity.

A variety of morpholine isosteres were evaluated, including *N*-methylpiperidine (**23**/**24**), sulfoxide (**17**/**18**), spiro (**21**/**22**), the ring opened linear (**19**/**20**) and oxetane (**10**/**11**) isosteres of which only the sulfoxide (**17**) was tolerated.

The morpholine group could also be truncated to the simple dimethylamino group (**15**/**16**) without loss of potency assuming the correct stereochemistry (**15**). Highly basic groups such as this can often introduce drug developability liabilities (e.g. CYP, hERG, lysosomal trapping), so it was encouraging that this basic centre could be replaced by an alcohol without loss of activity, assuming correct stereochemical configuration (**25**/**26**).

Modification at the C2 position of the piperidine ring was specifically highlighted as an effective way to enhance the inhibitor’s solubility, oral bioavailability, and efficacy.^13^ While our comprehensive SAR at this position supports optimisation of physicochemical properties at this vector, we saw no evidence of potency improvements. Indeed, Xue *et al*. recently reported that extensions off the morpholino vector at this position were required to achieve modest potency improvements.^15^

We therefore turned our attention to exploring the SAR at positions other than C2 piperidine. We hypothesised that truncating the ring to a pyrrolidine and substituting at C2 and C3 positions with alcohols could subtly probe the SAR in this region (**Table 2**). A general synthesis of compounds **30**-**39** and **41**-**46** is outlined in **Scheme 3**. Compound **40** was synthesised using a route similar to that reported previously (**Scheme 4**).^9^

**Scheme 3.**
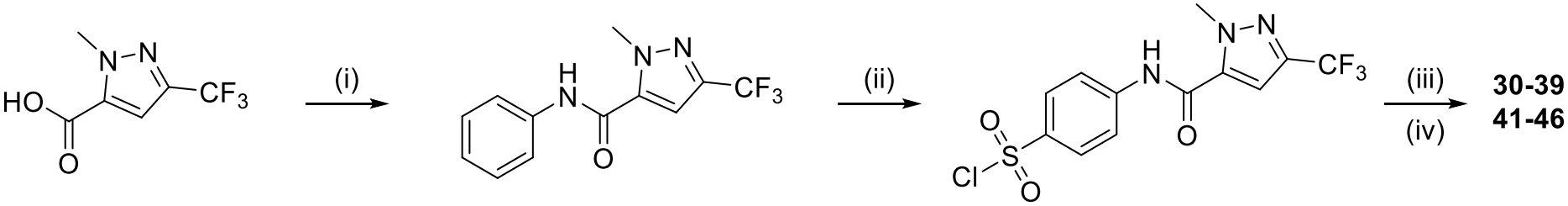
(i) Aniline, HATU, DIPEA, RT, 16 h (ii) Chlorosulfonic acid, 0 °C to RT, 2 h (iii) Amine, TEA, DCM, 0 °C to RT, 12 h (iv) Optional: Chiral separation

**Scheme 4.**
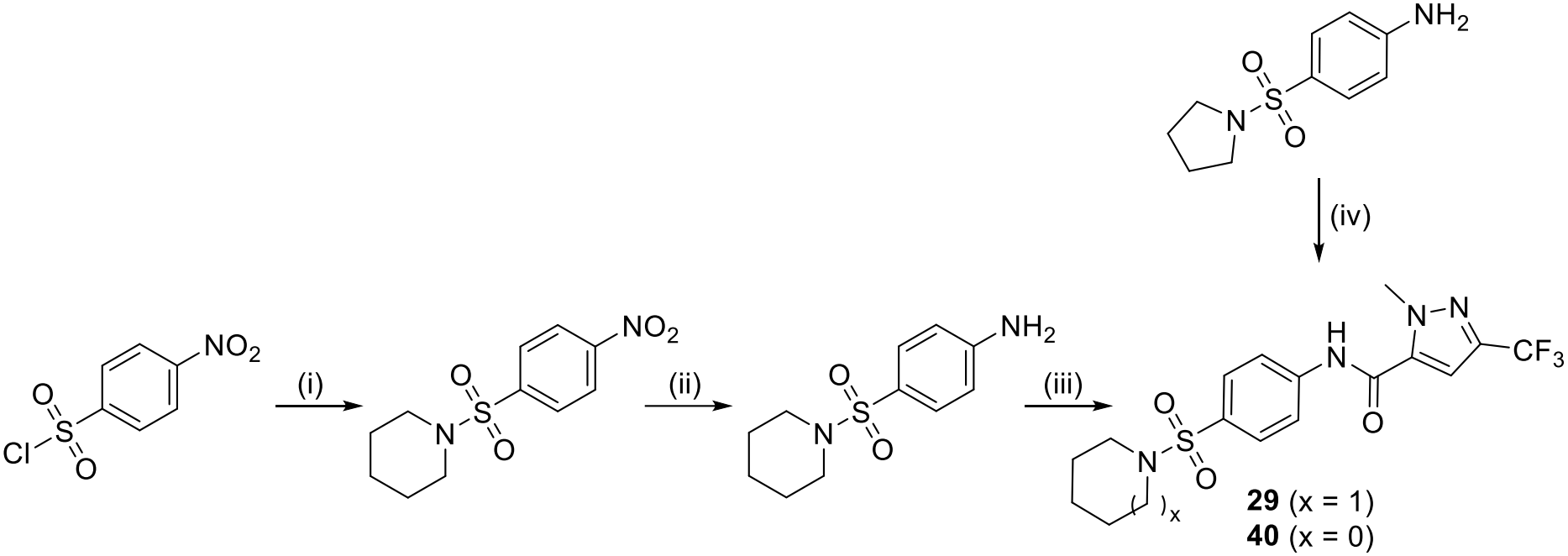
(i) Piperidine, DIPEA, DCM, 0-RT, 16 h (ii) H_2_ (50 psi), 10% Pd/C, EtOH, RT, 16 h (iii) 1-methyl-3-(trifluoromethyl)-1H-pyrazole-5-carbonyl chloride (**110**), DIPEA, DCM, 0-RT, 4 h (v) 1-methyl-3-(trifluoromethyl)-1H-pyrazole-5-carbonyl chloride (**110**), pyridine, DCM, RT, 5 h

As discussed above, we were surprised to find compound **40** showed no NiV activity despite its reported MeV activity. Direct addition of OH to the C3 position (**36**/**38**) or CH_2_OH to either C2 (**34**/**35**) or C3 (**37**/**39**) showed little improvement in activity. Still, activity could be restored by the addition of a pendant CH_2_CH_2_OH at the C2 (**32**/**33**) but not C3 (**30**/**31**) position, consistent with piperidine C2 SAR. Again, (**32**) was slightly more active than (**33**). Because the stereochemistry has not been unambiguously assigned, it is unclear whether the preference is for (*R*) or (*S*) at this position.

With a piperidine ring, the C3 position seems more important for activity, with even a simple OH (**46**) conferring 41% inhibition. In contrast to the 2-position, (*R*)-stereochemistry appeared most important for direct (**45**/**46**) or CH_2_ spaced (**43**/**44**) analogues. Extending this further to two CH_2_ units resulted in more active compounds with both isomers (**41**/**42**) showing activity and (**42**) being the most potent analogue we identified from our SAR work and the only compound to show <10 µM antiviral activity. In contrast to the recent analogues reported by Xue *et al*.,^15^ which extend from the morpholino vector of ERDRP-0519 to achieve < 10 µM potency, compound (**42**) represents a more ligand-efficient approach and illustrates potency improvements can be found within the existing ERDRP-0519 pocket. Compound (**42**) showed good solubility in both FaSSIF and FeSSIF media, moderate clearance in cross-species microsomes and evidence of permeability across CaCo-2 monolayers, albeit with an efflux flag (**Table 3**).

**Table 3.** *In vitro* ADMET for compound (**42**)

| **Cmpd No.** | **Kinetic solubility (µM)**<br>FaSSIF pH 6.5 / FeSSIF pH 5.8 | **Microsomal T<sub>½</sub> (min)**<br>m / r / h | **Caco-2 Permeability**<br>A-B P<sub>app</sub> (10<sup>-6</sup> cm/s) / ER |
|---|---|---|---|
| **42** | 196 / 121 | 44.0 / 30.4 / 31.4 | 5.7 / 4.4 |

#### SAR at the amide and sulfonamide position

We next investigated the sulfonamide and amide positions (**Table 4**). Synthetic routes to these targets were largely bespoke and are detailed in the Methods section.

**Table 4.**
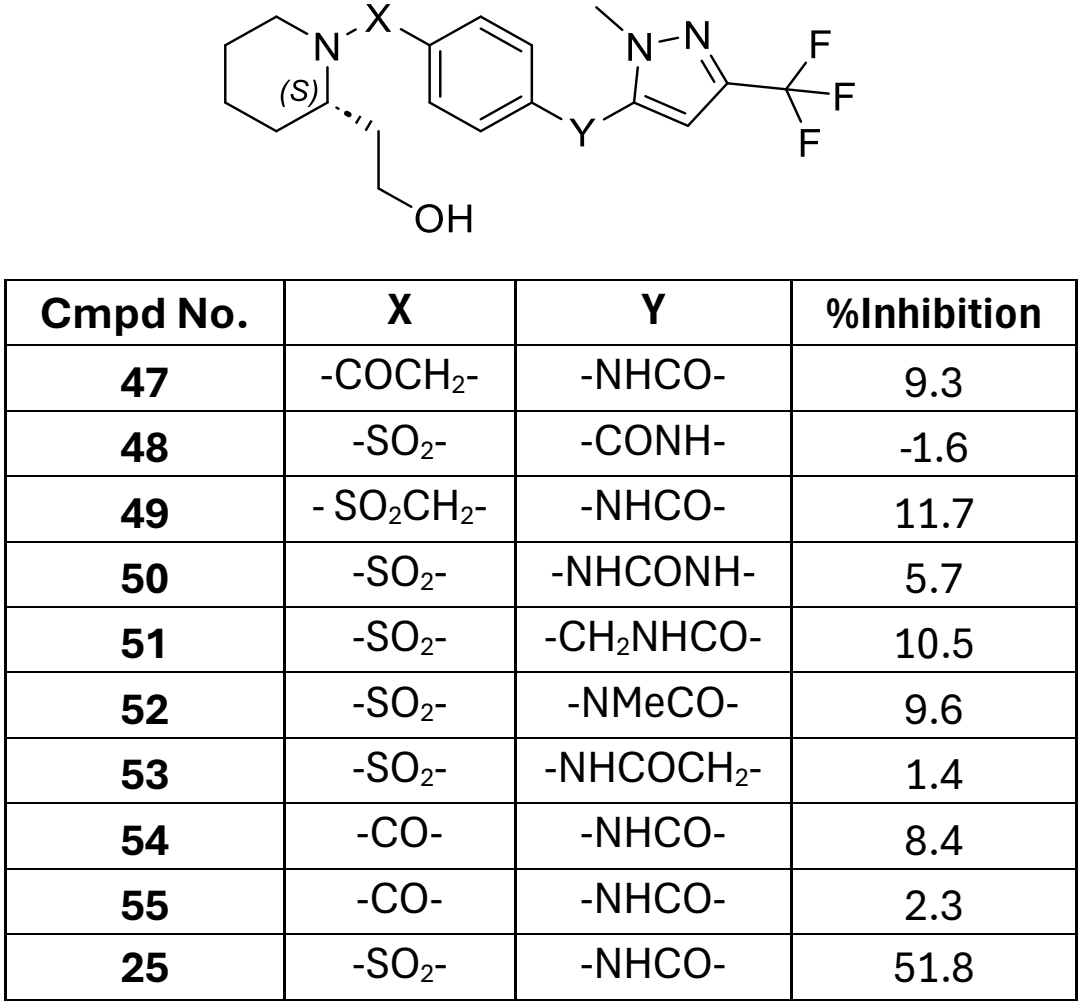
Effect of replacements of sulfonamide and amide on NiV anti-viral activity. Data are mean single-pont percentage inhibition at 20 µM from tecnical triplicate and a single biological replicate.

| **Cmpd No.** | **X** | **Y** | **%Inhibition** |
|---|---|---|---|
| **47** | -COCH<sub>2</sub>- | -NHCO- | 9.3 |
| **48** | -SO<sub>2</sub>- | -CONH- | -1.6 |
| **49** | - SO<sub>2</sub>CH<sub>2</sub>- | -NHCO- | 11.7 |
| **50** | -SO<sub>2</sub>- | -NHCONH- | 5.7 |
| **51** | -SO<sub>2</sub>- | -CH<sub>2</sub>NHCO- | 10.5 |
| **52** | -SO<sub>2</sub>- | -NMeCO- | 9.6 |
| **53** | -SO<sub>2</sub>- | -NHCOCH<sub>2</sub>- | 1.4 |
| **54** | -CO- | -NHCO- | 8.4 |
| **55** | -CO- | -NHCO- | 2.3 |
| **25** | -SO<sub>2</sub>- | -NHCO- | 51.8 |

Various replacements for both the sulfonamide and the amide linker were explored, including homologation (**49**/**51**/**53**), amide (**54**/**55**) and urea (**50**). All changes abolished activity and, whilst the large conformational changes likely induced by many of these changes make conclusions hard to draw, the fact that methylation of the amide NH (**52**) abolished activity may suggest this hydrogen-bond donor could be important for activity.

#### SAR at the central phenyl ring

A more limited investigation of substitution at the central phenyl ring was then conducted (**Table 5**). The general synthesis to compounds **56**-**62** is shown in **Scheme 5** with details in the Methods section.

**Table 5.** Effect of modifications to the central phenyl ring on NiV anti-viral activity. Data are mean single-pont percentage inhibition at 20 µM in technical triplicate and a single biological replicate.

| **Cmpd No.** | **R1** | **R2** | **R3** | **%Inhibition** |
|---|---|---|---|---|
| **56** | H | H | F | 25.9 |
| **57** | Me | Me | H | 13.9 |
| **58** | F | H | H | 40.4 |
| **59** | OMe | H | H | 35.5 |
| **60** | Me | H | H | 28.3 |
| **61** | H | H | Me | 25.2 |
| **62** | H | H | OMe | 16.9 |
| **25** | H | H | H | 51.8 |

**Scheme 5.**
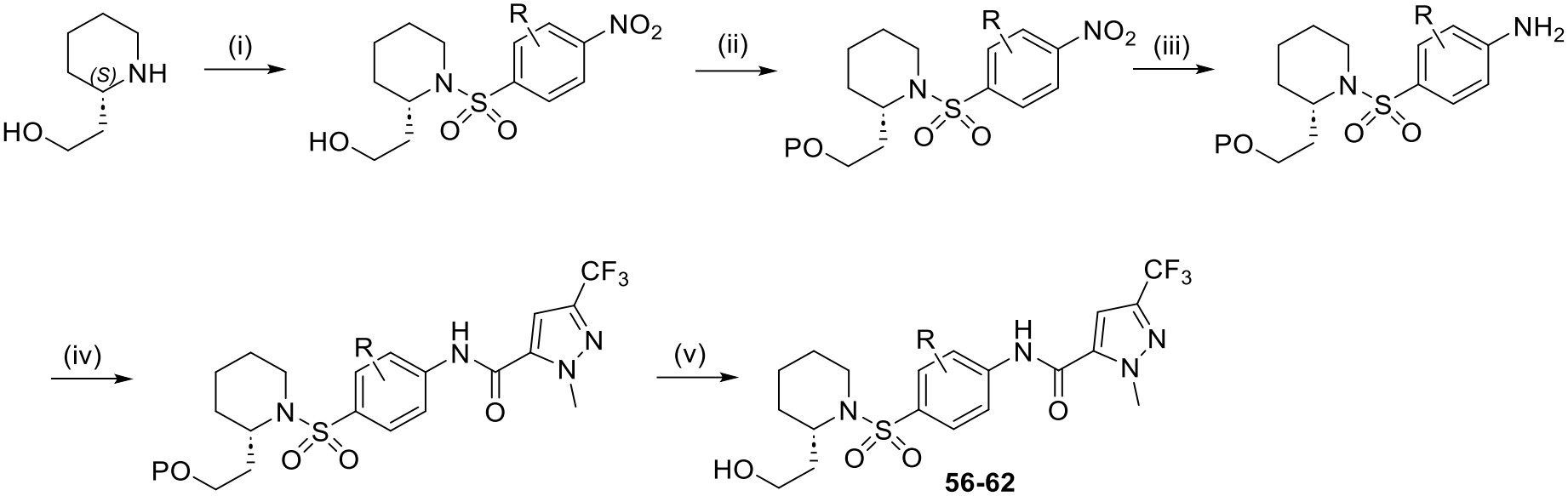
(i) Nitroarylsulfonylchloride, TEA, DCM, RT, 16 h (ii) P = TBS: TBSCl, imidazole, DMAP (cat.) DCM, RT, 16 h; P = OAc: Acetic anhydride, DMAP (cat.) DCM, RT, 1 h (iii) H_2_, 10% Pd/C, MeOH or EtOH, RT, 4 h (iv) 1-methyl-3-(trifluoromethyl)-1H-pyrazole-5-carbonyl chloride (**110**), TEA, DCM, RT, 16 h (v) P = TBS: TBAF, THF, RT, 16 h; P = OAc: K_2_CO_3_, MeOH, RT, 16 h.

Substitution at the *ortho* position was largely tolerated, with fluoro substituent (**58**) having negligible impact on activity. 2,6-dimethyl substitution (**57**) abolished activity, suggesting planarity of the phenyl ring could be important for activity. Limited exploration at the *meta* position was conducted but seemed not to be tolerated (**61**/**62**).

#### SAR of Trifluoropyrazole

Finally, we explored the SAR of the trifluorpyrazole ring, known to be critical for MeV activity (**Table 6**). The general synthesis to compounds **63**-**76** which evaluated the SAR around the central phenyl ring is shown in **Scheme 6**. The synthesis of compounds **77**-**81** are detailed in the Methods section.

**Table 6.** Effect of modifications to the trifluropyrazole ring on NiV anti-viral activity. *Arbritarily assigned sterochemistry. ^a^Data are mean single-pont percentage inhibition at 20 µM in tecnical triplicate with number of biological replicates in brackets. ^b^Data are presented as mean ± standard deviation with number of biological replicates in brackets.

| **Cmpd No.** | **R1** | **R2** | **%Inhibition<sup>a</sup>** | **pIC50<sup>b</sup>** | **pCC50<sup>b</sup>** |
|---|---|---|---|---|---|
| **63** | OH |  | 15.2 (1) |  |  |
| **64** | OH | *c*Pr | 2.25 (1) |  |  |
| **65** | OH | Me | 5.11 (1) |  |  |
| **66** | OH |  | 19.5 (1) |  |  |
| **67** | OH |  | -1.6 (1) |  |  |
| **68** | OH |  | 1.7 (1) |  |  |
| **69** | OH | 4-CF<sub>3</sub>Ph | 5.7 (1) |  |  |
| **70** | OH | 2-CF<sub>3</sub>Ph | 8.1 (1) |  |  |
| **71** | OH | 3-CF<sub>3</sub>Ph | 10.8 (1) |  |  |
| **72** | OH | Ph | 11.5 (1) |  |  |
| **73** | OH |  | 4.3 (1) |  |  |
| **74** | OH |  | 2.1 (1) |  |  |
| **75** | OH |  | 1.9 (1) |  |  |
| **76** | OH |  | 6.2 (1) |  |  |
| **77** | OH (S*) |  | 19.2 (1) |  |  |
| **78** | OH (R*) |  | 5.4 (1) |  |  |
| **79** | OH (S*) |  | 21.6 (1) |  |  |
| **80** | OH (R*) |  | 17.0 (1) |  |  |
| **81** | Morpholine |  | 19.0 (1) | < 4.3 (1) | < 4.3 (1) |
| **25** | OH |  | 51.8 (1) | 4.8 (1) | < 4.3 (1) |
| **1** | Morpholine |  | 41.3 ± 12.2 (2) | 4.8 ± 0.3 (5) | < 4.3 (1) |

**Scheme 6.**
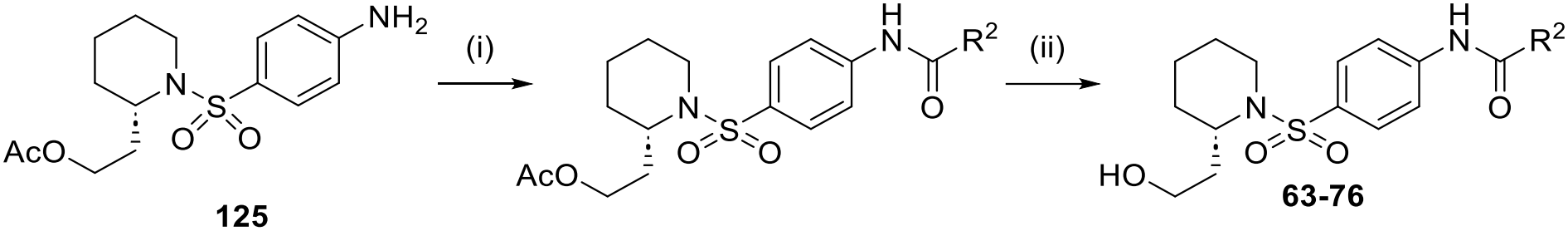
(i) **124**, ArCO_2_H, POCl_3_, pyridine, RT (ii) K_2_CO_3_, MeOH, RT, 3 h.

Various isoelectronic and isosteric replacements for the trifluoropyrazole ring were evaluated and none showed any activity. In agreement with the MeV SAR, removal of the trifluropyrazole (**64** and **65**) or replacement of the CF_3_ with a methyl (**81**) abolished activity, suggesting the trifluropyrazole is also critical for NiV activity.

### Computational analysis offers an explanation for the difference in activity between NiV and MeV

We conducted a series of computational experiments to rationalise why ERDRP-0519 (**1**) and its precursor compounds AS-136A (**29**) and 16677 (**40**) showed such greatly reduced activity against NiV when compared to MeV and also why the SAR around the morpholino position was so different between the viruses.

#### Stereochemical and conformational analyses suggest protein-ligand recognition is mediated by preferential stabilisation of (S)-compatible conformations

As discussed above, our data suggests that both MeV and NiV prefer (*S*)-stereochemistry at C2-substituted piperidines. A matched pair analysis of all enantiomeric pairs (whether stereochemistry was formally assigned or not) revealed that most (*R*) and (*S*) pairs are nearly isoenergetic (0.5-2 kcal/mol gap). This indicates that the observed (*S*)-stereochemical selectivity for NiV polymerase inhibition is driven not by thermodynamic stability but by exquisite binding-pocket recognition of the (*S*)-geometry.

Conformational ensemble analysis was carried out on ERDP-0519 (**1**) versus the unsubstituted piperidine ring analogue AS-136A (**29**). The torsion distribution of the piperidine ring was compared between the two compounds using clustering across the piperidine ring torsion vectors (6 in total) for a large pool of minimised conformers (**Figure 2**).

**Figure 2.**
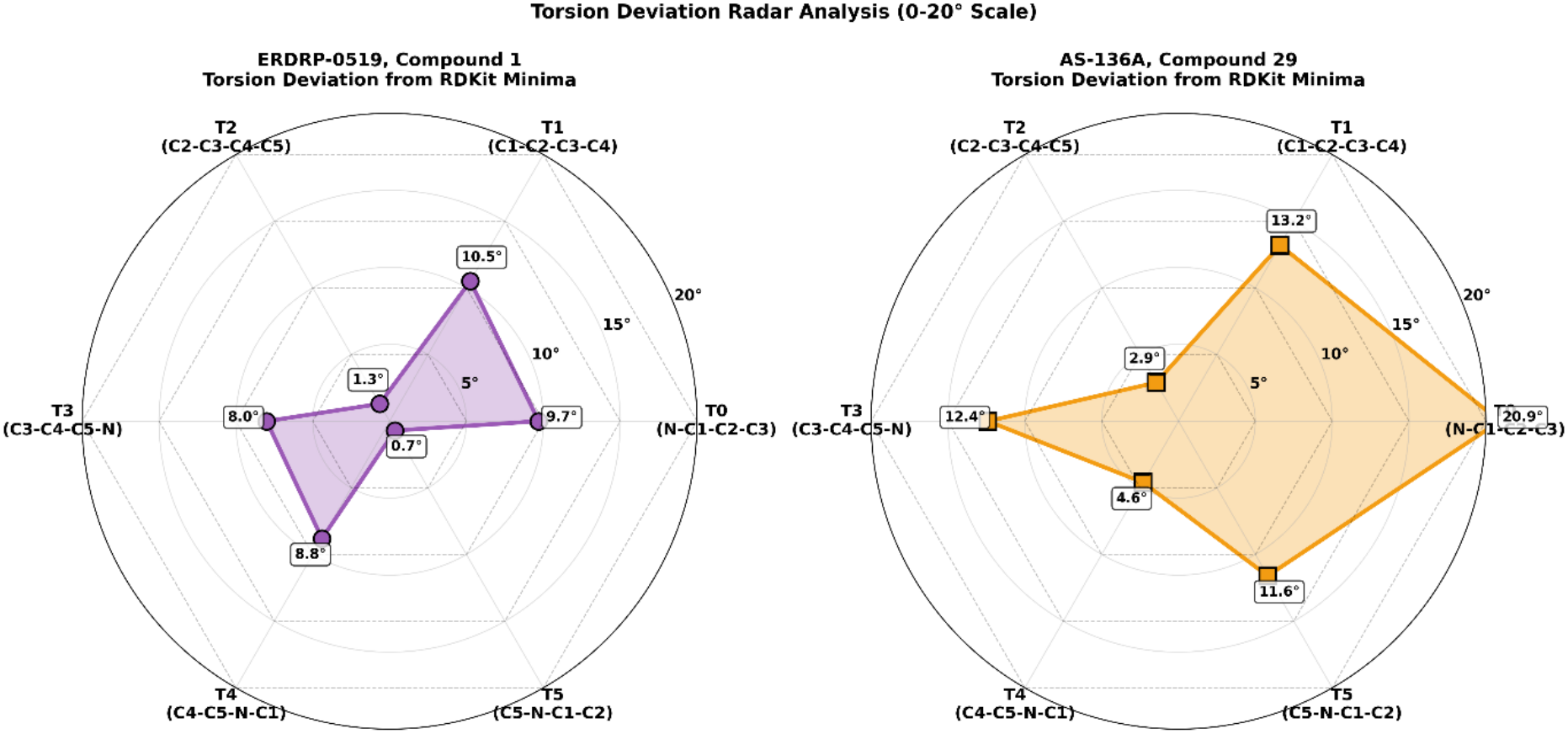
Torsional analysis of ERDP-0519 (**1**), left and AS-136A (**29**), right.

Interestingly, and challenging simple pre-organisational modes, the morpholine-substituted (*S*)-stereoisomer ERDP-0519 (**1**) displayed increased conformational flexibility with 14 distinct clusters dominated by chair forms (72%) as compared with the unsubstituted analogue AS-136A (**29**) that exhibited 8 clusters with predominantly twist forms of the ring (70%).

Although both compounds showed multimodal torsion distributions, ERDP-0519 (**1**) showed 6 additional distinct conformational states, suggesting the morpholine ring substitution biases the ring towards energetically favourable chair geometries. Despite this increased dynamic behaviour, (*S*)-selectivity is maintained, suggesting that protein-ligand recognition is mediated by preferential stabilisation of (*S*)-compatible conformations rather than ligand pre-organisation. This indicates a dynamic recognition mechanism in which the binding pocket selectively populates favourable conformers from a larger conformational ensemble.

#### ERDRP-0519 stabilises an inactive GDN-loop conformation in MeV, but not NiV

We examined the conserved Gly–Asp–Asn (GDN) catalytic loop and surrounding RdRp core using the cryo-EM NiV (PDB: 9KNZ) and high-resolution MeV (PDB: 9KNT) structures. The side-by-side comparison shown in **Figure 3** confirms strong conservation of the catalytic architecture and binding mode of ERDRP-0519; however, in MeV the secondary structure around the GDN loop is defined, whereas in NiV it is unstructured. This enhanced NiV flexibility seems to be driven by the absence of π–π stacking between the trifluropyrazole and F726, whereas strong π–π stacking is observed in MeV between the trifluropyrazole and the corresponding Y667. In contrast to the recent Xue *et al.* paper, our analysis does not predict an extra hydrogen bond to the trifluoromethyl group in MeV.

**Figure 3.**
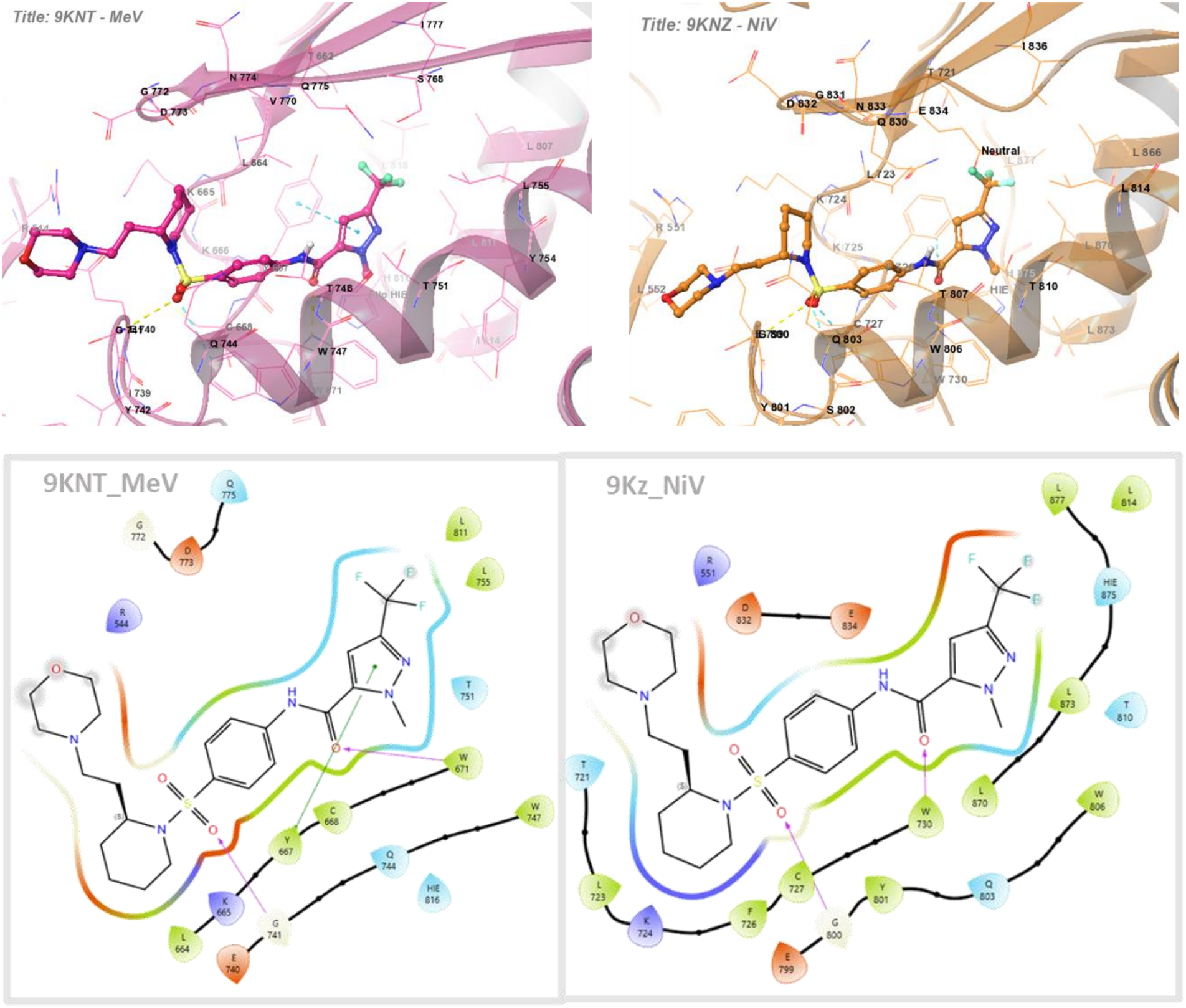
Interactions of ERDRP-0519 with MeV 9KNT and NiV 9KNZ. The GDN loop is unstructured in NiV and a π–π stack between the ligand and NiV F726 (equivalent to MeV Y667) is absent.

To investigate if this π–π stack could form and therefore stabilise the GDN loop in NiV, a homology model using 9KNT as the template was constructed. Multiple sequence alignment performed in Maestro MSA confirmed the correct placement of conserved RdRp motifs, including the H-motif, C-motif, and the GDN catalytic loop (see the sequence analysis in **Figure 4**). The alignment demonstrated high sequence similarity and identity across the core polymerase domains, supporting the suitability of MeV as a structural template. In the alignment, dots (.) denote positions with identical amino acids, while grey-highlighted residues indicate essential binding-site positions, reflecting strong conservation between MeV and NiV. Comparative inspection of these regions identified several MeV-to-NiV substitutions - Phe→Tyr, Ser→Cys, and Ala→Ser—that alter local polarity and side-chain orientation within the inhibitor-binding pocket. These differences were validated through structural overlay and incorporated into model refinement to accurately represent the NiV binding environment.

**Figure 4.**
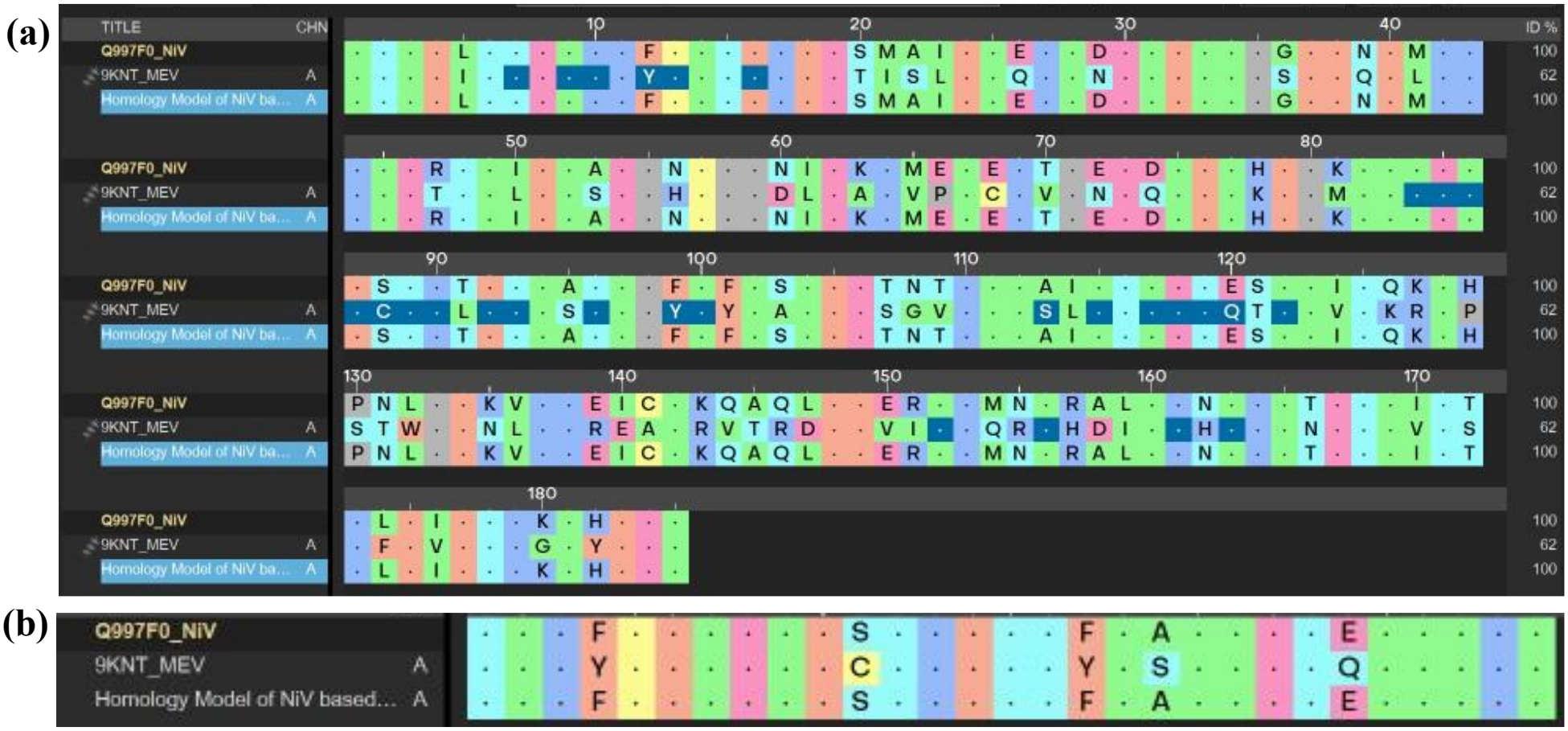
Sequence Analysis of Homology model of NiV and MeV: (a) Dots Represent Identical Residues: In the alignment, dots (.) indicate amino acids that are the same between RdRp catalytic domain of MeV and NiV, reflecting 62% sequence identity. Blue Highlight Marks the Binding Site: The residues highlighted in blue are essential for interaction. (This region is the focus of conservation and divergence analysis between MeV and NiV. (b) Binding site residues: The alignment shows amino acid differences between the 9KNT_MEV sequence and the NiV homology model, with notable substitutions at positions: Y→F

The π–π stack with the trifluoropyrazole remains absent in this homology model (**Figure 5**), with NiV engaging in π–π stacking with the phenyl ring of ERDRP. The inability of ERDRP-0519 to form this key interaction that ultimately locks the GDN loop into an inactive conformation could explain why the compound is far less potent an inhibitor of NiV than MeV, despite similar apparent affinities, which are driven by different interactions that do not result in complete inactivation of the polymerase.

**Figure 5.**
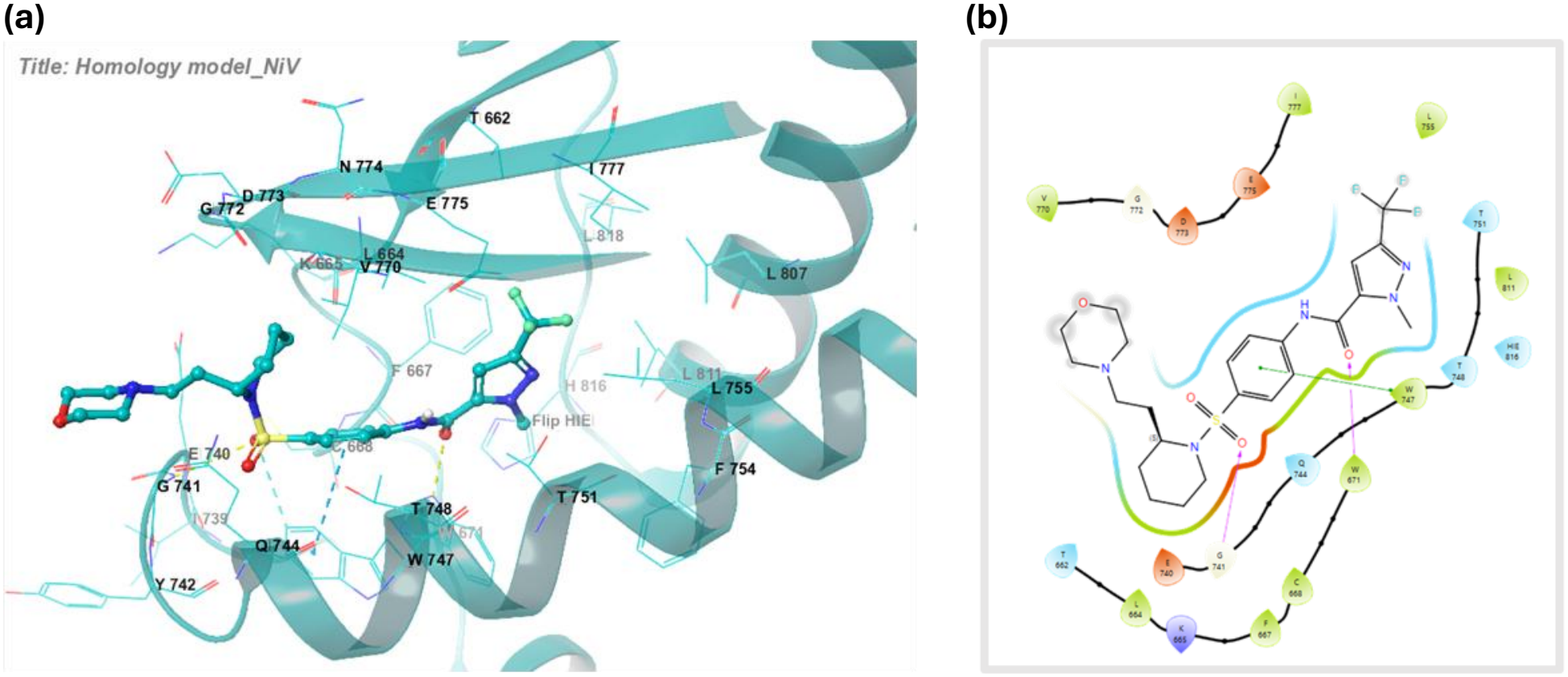
(a) Homology model of NiV with ERDRP-0519 (**1**). (b) Ligand interaction map.

#### Molecular dynamic simulations revealed that ERDRP-0519 has much lower ligand stability when bound to the NiV polymerase compared to MeV

Molecular dynamic simulations of (**1**), (**29**), (**40**) using the MeV crystal structure (PDB: 9KNT) showed a stable protein:ligand complex throughout the simulation. All 3 compounds showed similar interactions (**Figure 6**), but the π–π stack with the trifluoropyrazole was less critical and was only observed in the simulation with 16677 (**40**).

**Figure 6.**
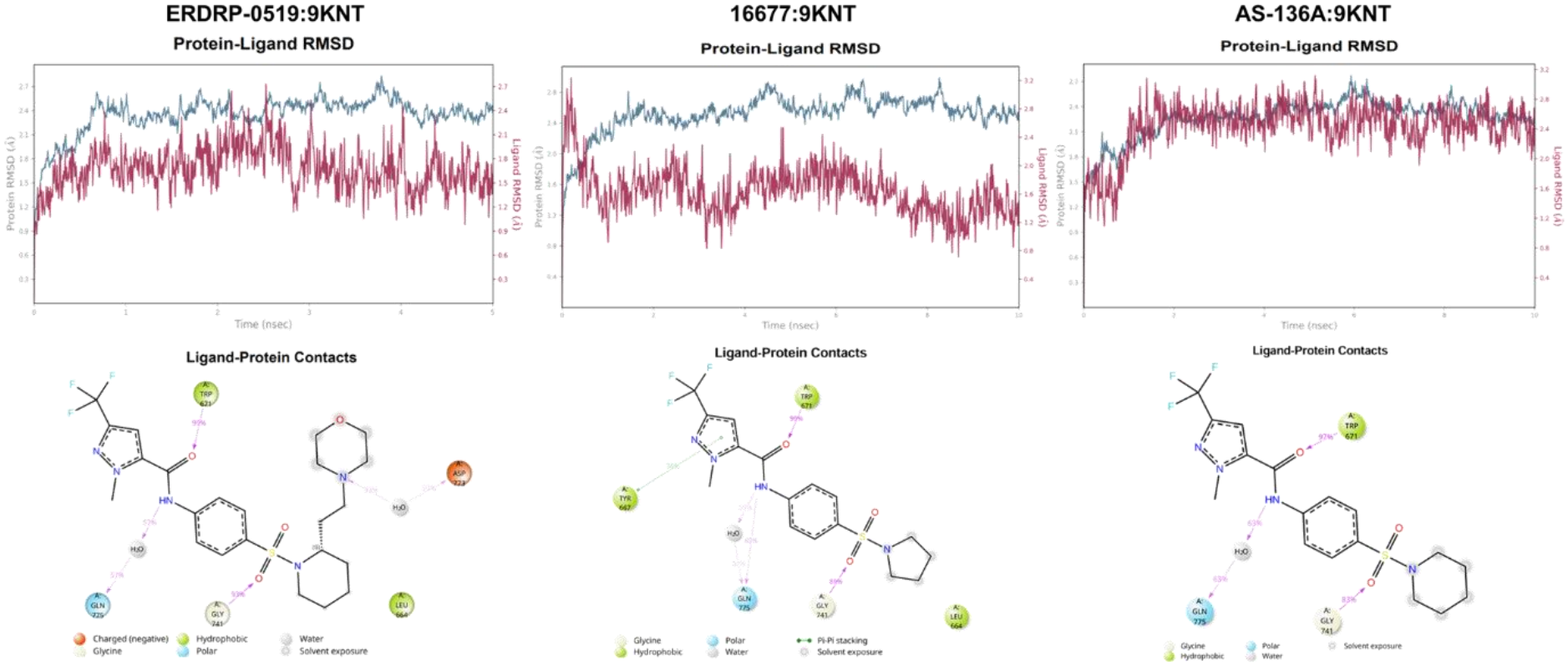
Molecular dynamic simulations and ligand interaction map of (**1**), (**29**), (**40**) using the MeV crystal structure (PDB: 9KNT).

In contrast, molecular dynamic simulations of (**1**), (**29**), (**40**) using our NiV homology model showed far less ligand stability (**Figure 7**), in particular for (**29**). We believe this instability explains reduced potency of these compounds for NiV over MeV. We would hypothesise that, despite similar K_D_ for the two polymerases, the kinetics of ERDRP-0519 binding to NiV will be much faster than that observed for MeV. We speculate that substitution at the 2-position of the piperidine ring is required to bias the chair conformation of the ring system sufficiently for key interactions to form with the NiV GDN loop, resulting in inactivation. These interactions, however, are still weaker and more transient than in MeV, likely because of the greater flexibility of the NiV GDN loop and, in particular, the weaker π–π stack with the trifluoropyrazole of NiV phenylalanine compared to the tyrosine of MeV.

**Figure 7.**
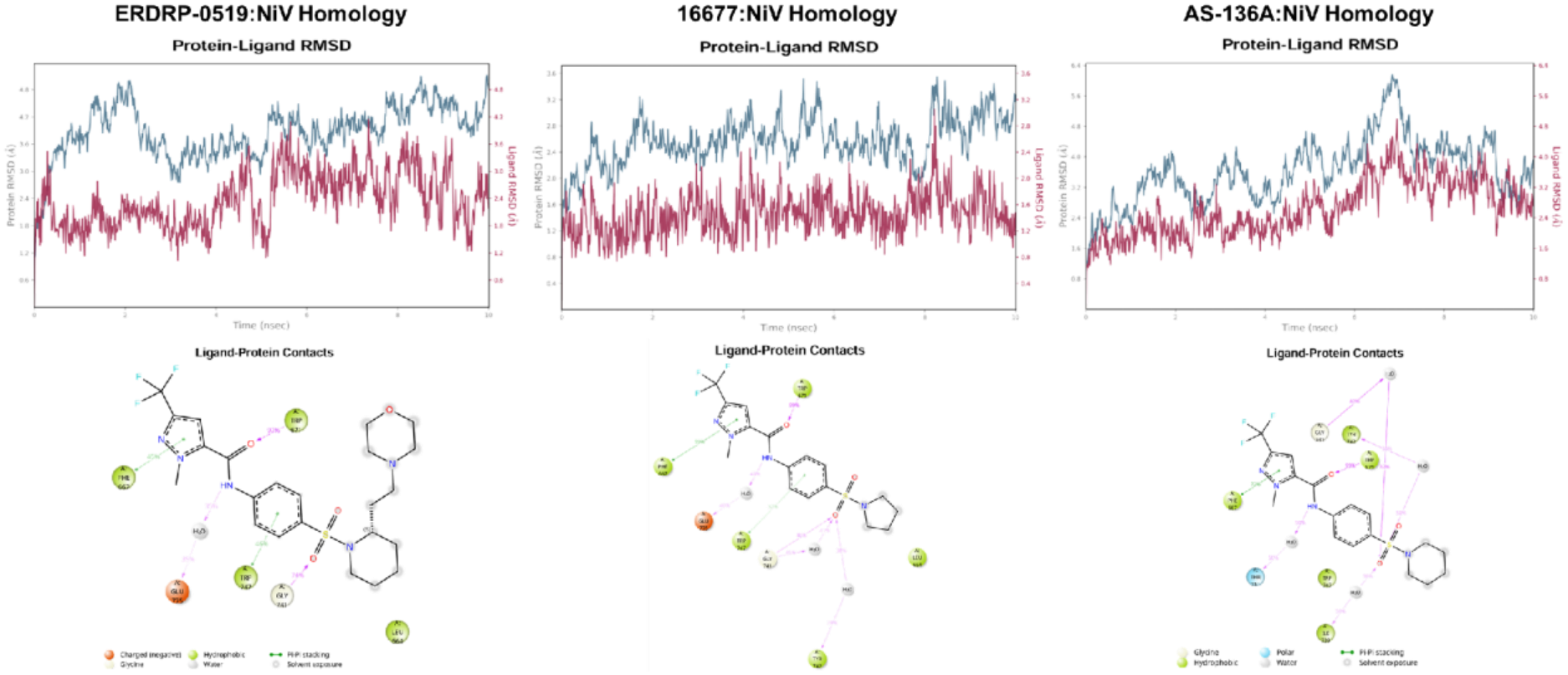
Molecular dynamic simulations and ligand interaction map of of (**1**), (**29**), (**40**) using our NiV homology model.

Our computational model is broadly consistent with the structural mechanism proposed by Xue *et al.*, ERDRP-0519 binds a conserved palm-domain pocket but is less effective in NiV because motif C/GDNE rearrangement and reduced interaction quality prevent efficient stabilisation of the inactive polymerase state. However, our data extend this model by showing that static binding models alone cannot explain the NiV SAR. Live-virus SAR, matched enantiomer analysis, and MD simulations indicate that productive NiV inhibition depends on dynamic stabilisation of a ligand–GDN-loop ensemble. Compounds can retain apparent pocket complementarity yet fail to maintain the inactive loop conformation, explaining why MeV-active analogues such as **29** and **40** are inactive against NiV.

### A NiV RdRp *in vitro* assay is predictive of live virus activity for ERDRP-0519 analogues

Towards the end of our project, various *in vitro* assays for the NiV polymerase began to emerge in the literature.^14^ We tested a selection of our compounds in an assay developed by Pan *et al*. the details of which are described in brief in the Experimental section and are the subject of a separate manuscript in preparation.

A correlation of the single-point inhibition from both assays (NiV-RdRp at 10 µM, NiV-M at 20 µM, **Supplementary Table 2**, **Figure 8**) showed a strong trend, with a R^2^ value of 0.57. Compounds (**5**) and (**6**) are notable outliers, inactive in the RdRp assay but showing >30% inhibition in the live-virus assay. When these compounds were later tested in dose-response in the RdRp assay, they showed weak but measurable IC_50_ values and around 20% inhibition at 10 µM and so appear to be false negatives from the single point data. Removing these data would improve the single-point correlation to an R^2^ of 0.73.

**Figure 8.**
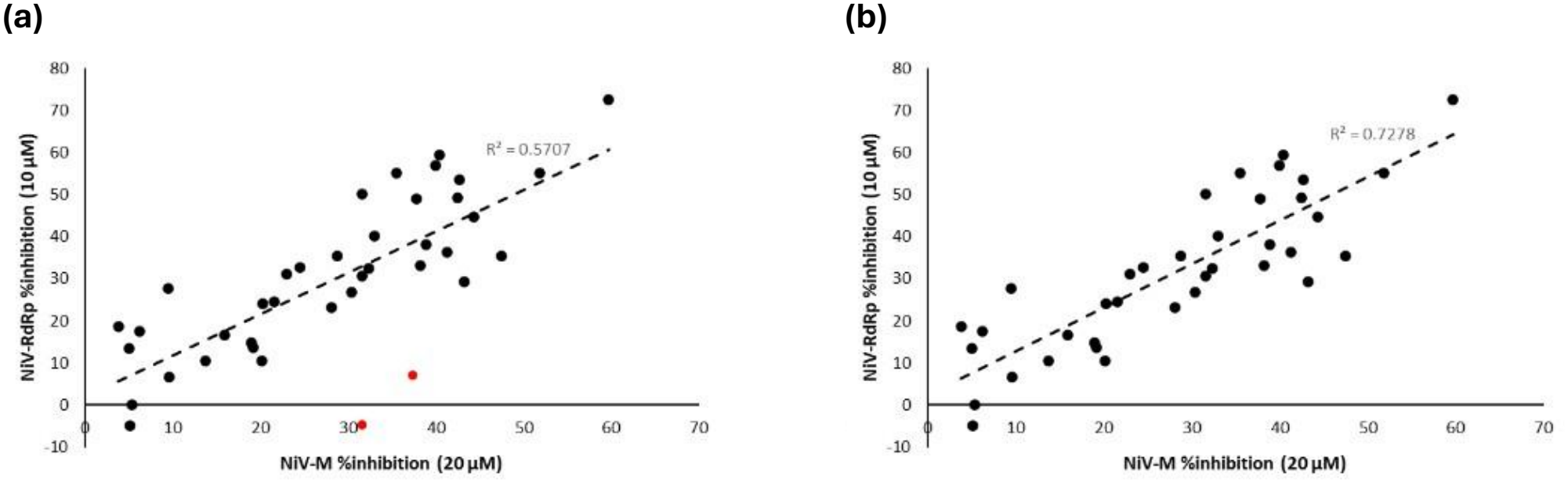
(a) Correlation in single point testing of 39 compounds (see **Supplementary Table 2**) tested in the NiV RdRp assay (10 µM) and the NiV-M live-virus assay (20 µM). (b) Removal of two outliers (red dots, discussed in main text) brings the correlation between the two assays to an R^2^ of 0.73.

14 of these compounds had IC_50_ values determined in both assays (**Table 7**). Compounds were consistently more active in the RdRp assay than in the live-virus experiment, but most compounds shared pIC_50_ values within 0.5 log. The rank order of activities was very similar, particularly for sub-10 µM compounds, which tracked very well with observed live-virus potencies. The RdRp assay confirms that compounds **29** and **40** were at least 0.5-log less active than compound **1**. Collectively, the single-point and IC_50_ data suggest that this assay is a suitable surrogate for NiV activity, at least for this chemical series. This validation should therefore enable accelerated future drug discovery efforts against this virus, with compounds showing sub-300 nM activity in the RdRp assay likely to show µM activity against the virus.

**Table 7.** Comparison of pIC50 data between NiV RdRp and live-virus assays. ^a^Data are mean ± standard deviation with the number of replicates in brackets.

| **Cmpd No.** | **RdRp pIC<sub>50</sub><sup>a</sup>** | **NiV pIC<sub>50</sub><sup>a</sup>** |
|---|---|---|
| **1** | 5.2 ± 0.1 (3) | 4.8 ± 0.3 (5) |
| **15** | 5.0 ± 0.1 (3) | 4.8 |
| **17** | 5.1 ± 0.1 (3) | 4.4 |
| **23** | 5.1 ± 0.1 (3) | 4.7 |
| **25** | 5.2 ± 0.1 (3) | 4.8 ± 0.2 (2) |
| **26** | 5.1 ± 0.1 (3) | 4.7 |
| **27** | 5.0 ± 0.1 (2) | 4.5 |
| **28** | 5.0 ± 0.1 (2) | < 4.3 |
| **29** | 4.6 ± 0.1 (2) | < 4.3 |
| **32** | 4.9 ± 0.1 (3) | 4.7 |
| **40** | 4.4 ± 0.1 (2) | < 4.3 |
| **41** | 5.0 ± 0.1 (2) | 4.8 |
| **42** | 5.5 ± 0.1 (4) | 5.0 ± 0.1 (2) |
| **81** | 4.9 ± 0.1 (2) | < 4.3 |

## Conclusions

NiV is a virus of pandemic potential, with the potential to cause devastating illness. Our data show that the advanced MeV compound ERDP-0519, despite having similar affinity for the NiV polymerase, is significantly less active against NiV virus because of the greater conformational flexibility of the NiV GDN loop and its inability to form a key interaction with the more electron-deficient phenylalanine. ERDP-0519 is therefore unlikely to be suitable as a “late-stage” compound in the event of a serious NiV outbreak or pandemic. Our live-virus SAR shows that optimising the ERDP-0519 scaffold for improved potency against NiV is highly challenging, and that novel scaffolds are likely required to identify potent inhibitors of this polymerase. Our data also suggest the potential surrogate Cedar live-virus model may not be suitable for the discovery and development of NiV inhibitors. Our data support using *in vitro* NiV RdRp assays as predictive models, reducing the need for testing in live-virus NiV assays under high-level containment and enabling high-throughput drug discovery against this challenging virus.

## Experimental Section

### MTT cytotoxicity testing

Overall 10.000 Vero cells (Nuvonis, Austria) / well were seeded 1 day prior to test on 96-well plate in 100 µl DMEM with 5% FBS (Euroclone, Italy). Test compounds were diluted in serum-free DMEM to 2x final concentration and added to the plate in at least triplicate. The final concentration of test compounds for single point viability was 20 µM and for dose-response CC_50_ determination the top concentration was 50 µM with 1:2 serial dilution. The plates were incubated at 37 °C in a humidified CO_2_ incubator for 48 hours whereupon the cells were visually checked by microscope and evidence of precipitation was noted. The MTT assay (Sigma-Aldrich, Germany) was performed according to the kit description. Optical density (OD) was read using CLARIOstar Plus Microplate Reader (BMG LABTECH, Germany). The blank corrected OD values from cells treated with DMSO (0.4%) were used to define 100% viability and compound toxicity was assessed relative to this. Mean viability at each concentration was plotted using CDD Vault software (Collaborative Drug Inc, USA). The top and bottom of the curves were fixed to 0 and 100% respectively and the IC_50_ was determined from a non-linear regression curve and the negative logarithm of this value reported as pCC_50_.

### NiV-M Live-Virus Testing

NiV-M propagation was performed under BSL-4 containment conditions at the National Biosafety Laboratory of the National Institute of Public Health (ONI, Hungary). Overall, 10,000 Vero cells (Nuvonis, Austria) / well were seeded 1 day prior to test on 96-well plates in DMEM with 5% FBS (Euroclone, Italy). Compounds in at least triplicate were added in equal part of 100 TCID_50_ Nipah virus Malaysia (isolate UMMC1 GenBank-AY029767, University of Malaya, Kuala Lumpur, Malaysia) in a separate plate, to 2x final assay concentration. 100 µl of compounds and virus were added to the Vero cell culture. For single point testing, the final concentration of the test compounds was typically 20 µM and for dose-response IC_50_ determination the top concentration was typically 50 µM with 1:2 serial dilution. The plates were incubated at 37 °C in a humidified CO_2_ incubator for 48 hours. For viral inactivation, 50 µL of culture supernatant was treated with AVL buffer and 96% ethanol (Qiagen, Germany) in accordance with the validated inactivation procedures established by the National Biosafety Laboratory, at ONI, Hungary. The treated samples were subsequently transferred out of the BSL-4 facility for downstream analyses.The RNAs were isolated with QIAsymphony DSP Virus/Pathogen Mini Kit (Qiagen, Germany) using external lysis protocol of QIAsymphony SP instrument according to the kit description. External process control was used to control the nucleic acid isolation and RT-qPCR. The NiV-M copy numbers were determined with RT-qPCR as previously described^17^ using a LightCycler 480 Platform II (Roche, Germany) with automated second derivative evaluation method with automated copy number calculation. The copy number control was determined previously with QX200 AutoDG Droplet Digital PCR System (BioRad, USA) using the same primers and probe. For single point assessment, the log[copy number] from cells treated with virus and DMSO (0.4%) were used to define 0% inhibition and compound activity was assessed relative to this. 20 µM Remdesivir was used as a positive control and typically showed 80% inhibition at this concentration. For IC_50_ determinations, the log[copy number] from cells treated with virus and DMSO (0.4%) and with 20 µM Remdesivir were used to define 0% and 100% inhibition respectively. Mean log[copy number] at each concentration was plotted using CDD Vault software (Collaborative Drug Inc, USA). The top and bottom of the curves were fixed to 0 and 100% respectively and the IC_50_ was determined from a non-linear regression curve and the negative logarithm of this value reported as pIC_50_.

### RdRp Assay

The full details of this assay as the subject of a pending publication. In brief, 293T cells were seeded at 5x10^6^ cell per 10 cm dish, co-transfected with NiV L, P, N and reporter plasmids using X-tremeGene according to the manufacture’s instruction. The cells were split into 384w plate Corning 3570 at 6000 cells/well at 24h post transfection. The RdRp activity reflected by the Nano-Luciferase activity was measured at 72h after splitting into plates, using Nano-Glo® Dual-Luciferase Reporter Assay System according to the manufacture’s instruction. The cell transfected with P, N, reporter plasmids and without L was used as positive control (fully inhibited). The cell transfected with L, P, N and reporter plasmid with no compound was treated as negative control. The NanoLuc/FLuc ratio for each well was calculated and normalised to %inhibition using CDD Vault software (Collaborative Drug Inc, USA). IC_50_ curves were plotted using CDD Vault software (Collaborative Drug Inc, USA). The top and bottom of the curves were fixed to 0 and 100% respectively and the IC_50_ was determined from a non-linear regression curve and the negative logarithm of this value reported as pIC_50_.

### Computational Chemistry

A NiV L-polymerase homology model was generated using the MeV L-protein structure (PDB 9KNT) as the structural template. Multiple sequence alignment performed in Maestro (Schrödinger) established the sequence correspondence of conserved RNA-dependent RNA polymerase (RdRp) motifs, including the H-motif, C-motif, and catalytic GDN loop. The alignment showed approximately 62% sequence identity across the analysed RdRp catalytic region, supporting the suitability of the MeV polymerase as a structural template for modelling the corresponding NiV region.

Comparative analysis of the aligned sequences and binding-site regions was used to identify conserved residues and MeV-to-NiV substitutions within the inhibitor-binding pocket. Homology modelling was performed using Prime (Schrödinger), including refinement of relevant loop regions and optimization of side-chain conformations. The resulting model was subsequently minimized using the OPLS4 force field. Model quality was assessed by Ramachandran analysis and inspection of the geometry of the catalytic GDN-loop region, and the resulting NiV model was subsequently used for molecular docking and molecular dynamics studies.

Molecular dynamics (MD) simulations were performed using the Desmond MD package within the Schrödinger Maestro environment to assess the structural stability of the NiV and MeV polymerase complexes and characterize protein-ligand interactions. Docked protein-ligand complexes were prepared using the Protein Preparation Wizard. Missing hydrogen atoms were added, bond orders were assigned, protonation states of ionizable residues were generated at pH 7.0 ± 2.0, and the hydrogen-bonding network was optimized, followed by restrained minimization using the OPLS4 force field.

Each protein-ligand complex was placed in an orthorhombic simulation box with a 10 Å buffer and solvated using the TIP3P explicit-water model. Sodium (Na⁺) and chloride (Cl⁻) ions were added to neutralize the systems and establish a 0.15 M salt concentration. The OPLS4 force field was used for the simulations.

Prior to production MD, the solvated systems underwent energy minimization followed by the Desmond relaxation protocol, comprising restrained minimization and short equilibration stages under NVT and NPT conditions. The systems were equilibrated to 300 K, with positional restraints on heavy atoms progressively released.

Production MD simulations were conducted under periodic boundary conditions using the NPT ensemble at 300 K and 1.01325 bar. Temperature and pressure were controlled using the Nosé-Hoover thermostat and Martyna-Tobias-Klein Baro stat, respectively. Long-range electrostatic interactions were treated using the particle mesh Ewald (PME) method, and a 9.0 Å cutoff was applied for short-range van der Waals interactions. A 5 ns simulation was performed for the MeV 9KNT reference system, whereas 10 ns simulations were performed for the 9KNT complexes with compounds (**29**) and (**40**) and for the NiV homology-model complexes with (**1**), (**29**), (**40**).

Trajectory analyses included protein backbone root-mean-square deviation (RMSD), ligand RMSD relative to the initial binding pose, protein-ligand contact-frequency analysis, and hydrogen-bond occupancy analysis. Protein-ligand interaction timelines generated using the Maestro Simulation Interaction Diagram were used to identify residues contributing to ligand recognition and stabilization during the simulations

### Chemical Synthesis and Characterisation

#### General Methods

All starting materials, reagents and catalysts were sourced from reputable suppliers (including Merck, BLD, Combi blocks, TCI, Pharma block, Angene, Enamine) and used as supplied. All reactions are performed in oven dried glassware using laboratory grade or dry solvents either in presence of nitrogen or argon gas unless otherwise specified.

Column purifications were performed using a Telydyne ISCO Nextgen 300 MPLC system using LR grade solvents and Redisep columns. Reverse phase preparative purifications were accomplished using either Waters Mass Prep-3767 with QDA MS detector or Shimadzu-FRC-40 with UV detector or Gilson GX-271 with UV detector systems.

NMR spectra were recorded on Bruker AVANCE NEO 400 or AVANCE III 400 or Varian MR400 instruments. LCMS analyses were performed using either Waters Acquity UPLC H Class plus with SQD2 or Agilent 1290 infinity II or Shimadzu LCMS 2020 systems. HPLC analyses were performed using either Waters ARC HPLC with PDA detector or Shimadzu I Series 2050 C or Waters acquity UPLC H Class plus systems. Chiral HPLC and SFC analysis were performed using Shimadzu P-Series or Waters alliance 2487 instruments and Waters UPC2 or Shimadzu nexera SFC Analytical instruments respectively. HRMS analyses were performed using Thermo scientific Orbitrap Exploris 120 HRMS - UPLC Acquity and Thermo scientific Orbitrap Exploris 240 HRMS- UPLC vanquish thermos systems.

### Synthesis of (*S*)-1-methyl-*N*-(4-((2-(2-morpholinoethyl) piperidin-1-yl)sulfonyl) phenyl)-3- (trifluoromethyl)-1*H*-pyrazole-5-carboxamide (1)

#### Step 1: Synthesis of 1-methyl-3-(trifluoromethyl)-1H-pyrazole-5-carboxylic acid

##### 82

To a stirred solution of 1-methyl-3-(trifluoromethyl) pyrazole (6 g, 39.97 mmol, 1eq) in THF (120 mL) was added LDA (2.0 M) in THF (29 mL, 59.96 mmol, 1.5 eq) at −78 °C drop wise. The reaction mixture was stirred at −78 °C for 2 h. Then dry ice CO_2_ (17.5 g, 399 mmol, 10 eq) was added at −78 °C. The resulting reaction mixture was stirred at −78 °C for 2 h. The reaction mixture was diluted with water (200 mL) and washed with ether (200 X 2 mL), pH adjust to 12 of aqueous layer by using 2N aqueous sodium hydroxide, again washed with ether 2 times (2 X 200 mL) and pH of the aqueous layer was adjusted to 2-3 using 2N HCl and extracted by Ethyl Acetate (300 x 2 mL). The organic layer was dried over Na_2_SO_4_, filtered, and concentrated under vacuum to afford **82** (3.2 g, 41 %). The crude was used directly in the next step without further purification. LCMS: *m/z* 193.2 [M-H]^-^.

#### Step 2: Synthesis of benzyl (S)-2-(2-hydroxyethyl) piperidine-1-carboxylate

##### 83

To a stirred solution of 2-[(2S)-2-piperidyl] ethanol (3 g, 23.22 mmol, 1 eq) and sodium bicarbonate (5.86 g, 69.65 mmol, 3 eq) in acetone (30 mL) and water (30 mL) was added benzyl chloroformate (5.25 g, 30.18 mmol, 1.3 eq) at 0 °C. The resulting reaction mixture was stirred at room temperature for 16 h. The reaction mixture was diluted with water (200 mL), extracted with ethyl acetate (2 X 500 mL). The combined organic layer was washed with brine (500 mL), dried over Na_2_SO_4_, filtered and concentrated under vacuum to afford **83** (5.1 g, 73 %) as a colourless liquid. The crude was used directly in the next step without further purification. LCMS: *m/z* 264.2 [M+H]^+^.

#### Step 3: Synthesis of benzyl (S)-2-(2-((tert-butyldimethylsilyl)oxy)ethyl)piperidine-1-carboxylate

##### 84

To a stirred solution of crude **83** (3.2 g, 12 mmol, 1 eq) in DMF (35 mL) was added imidazole (2.1 g, 30 mmol, 2.5 eq) and *tert*-butyl dimethyl chlorosilane (2.3 g, 15 mmol, 1.2 eq) at 0 °C. The resulting reaction mixture was stirred at room temperature for 16 h. The reaction mixture was diluted with water (200 mL), then extracted with heptane (2 x 500 mL), the combined organic layer was dried over Na_2_SO_4_, filtered and concentrated under vacuum to afford **84** (4.1 g, 89 %) as a colourless liquid. The crude was used directly in the next step without further purification. LCMS: *m/z* 378.1[M+H]^+^.

#### Step 4: Synthesis of (S)-2-(2-((tert-butyldimethylsilyl)oxy)ethyl)piperidine

##### 85

To a stirred solution of crude **84** (4 g, 10.59 mmol, 1 eq) in ethanol (40 mL) was added 10% palladium (2 g). The reaction mixture was stirred at room temperature for 16 h under H_2_ (50 psi). The reaction mixture was concentrated under vacuum, extracted with EtOAc (2 X 50 mL). The combined organic layer was filtrate, dried over Na_2_SO_4_ concentrated under vacuum to afford **85** (2.1 g, 24 %) as a colourless oil. The crude product was directly used in the next step without further purification.^1^H NMR (400 MHz, DMSO-d_6_) δ = 3.66 (t, *J* = 6.2 Hz, 2H), 3.16 - 3.09 (m, 2H), 2.76 (br s, 1H), 2.65 (t, *J* = 12.0 Hz, 1H), 1.63 - 1.10 (m, 8H), 0.88 - 0.81 (s, 9H), 0.03 (s, 6H).

#### Step 5: Synthesis of (S)-2-(2-((tert-butyldimethylsilyl)oxy)ethyl)-1-((4-nitrophenyl) sulfonyl)piperidine

##### 86

To a stirred solution of crude **85** (1.8 g, 7.4 mmol, 1 eq) in DCM (5 mL) was added N, N-Diisopropylethylamine (4.05 mL, 22 mmol, 3 eq) and 4-nitrobenzenesulfonyl chloride (2.12 g, 9.6 mmol, 1.3 eq) at 0 °C. The resulting reaction mixture was stirred at room temperature for 16 h. The reaction mixture was concentrated under vacuum to obtain crude. The crude was purified by combi flash column chromatography eluted with 30% EtOAc in heptane and pure fractions was concentrated under vacuum to afford **86** (2.5 g, 79%) as a white colour. ^1^H NMR (400 MHz, DMSO-d_6_) δ = 8.40 (d, *J* = 8.3 Hz, 2H), 8.07 (d, *J* = 8.6 Hz, 2H), 4.12 (d, *J* = 5.8 Hz, 1H), 3.73 (d, *J* = 13.2 Hz, 1H), 3.53 - 3.47 (m, 2H), 3.05 (t, *J* = 13.4 Hz, 1H), 1.69 (q, *J* = 6.4 Hz, 2H), 1.53 - 1.40 (m, 4H), 1.33 - 1.25 (m, 1H), 1.08 (d, *J* = 13.2 Hz, 1H), 0.85 (s, 9H), 0.01 (s, 6H) ppm. LCMS: *m/z* 429.2 [M+H]^+^.

#### Step 6: Synthesis of (S)-4-((2-(2-((tert-butyldimethylsilyl)oxy)ethyl)piperidin-1-yl)sulfonyl)aniline

##### 87

To a stirred solution of **86** (380 mg, 0.88 mmol, 1 eq) in Ethanol (4 mL) was added 10% Palladium (190 mg). The resulting reaction mixture was stirred at room temperature for 16 h under (40 psi) H_2_. The reaction mixture was concentrated under vacuum to afford **87** (300 mg, 84%) as a colourless semisolid. The crude was used directly in the next step without further purification. LCMS: *m/z* 399.2 [M+H]^+^.

#### Step 7: Synthesis of (S)-N-(4-((2-(2-((tert-butyldimethylsilyl) oxy)ethyl)piperidin-1-yl)sulfonyl)phenyl)-1-methyl-3-(trifluoromethyl)-1H-pyrazole-5-carboxamide

##### 88

To a stirred solution of **87** (1 g, 2.50 mmol, 1 eq) and **82** (0.73 g, 3.76 mmol, 1.5 eq) in pyridine (10 mL) was added phosphoryl chloride (0.69 mL, 7.52 mmol, 3 eq) at 0 °C. The resulting reaction mixture was stirred at room temperature for 16 h. The reaction mixture was diluted with water (100 mL) and extracted with ethyl acetate (300 mL). The combined organic layer was dried over Na_2_SO_4_, filtered and concentrated under vacuum to obtain crude. The crude was purified by combi flash column chromatography eluted with 30% EtOAc in heptane to afford **88** (970 mg, 67 %) as a colourless semi-solid. LCMS: *m/z* 575.2 [M+H]^+^.

#### Step 8: Synthesis of (S)-N-(4-((2-(2-hydroxyethyl)piperidin-1-yl)sulfonyl)phenyl)-1-methyl-3-(trifluoromethyl)-1H-pyrazole-5-carboxamide **25**

To a stirred solution of **88** (970 mg, 1.68 mmol, 1 eq) in THF (5 mL) was added TBAF (1.0 M) in THF (2.5 mL, 2.53 mmol, 1.5 eq) at 0 °C. The resulting reaction mixture was stirred at room temperature for 4 h. The reaction mixture was diluted with water (300 mL) and extracted with ethyl acetate (500 mL). The combined organic layer was dried over Na_2_SO_4_, filtered and concentrated under vacuum to obtain crude. The crude was purified by combi flash column chromatography eluted with 55% EtOAc in Heptane to afford **25** (450 mg, 58 %) as a yellow semisolid. LCMS: *m/z* 461.3 [M+H]^+^. A sample of this material was used to confirm the absolute stereochemistry of **25** and **26** (*vida infra*) by comparison of retention times on chiral HPLC.

#### Step 9: Synthesis of (S)-1-methyl-N-(4-((2-(2-oxoethyl) piperidin-1-yl)sulfonyl)phenyl)-3-(trifluoromethyl)-1H-pyrazole-5-carboxamide

##### 89

To a solution of oxalyl chloride (109 mg, 0.86 mmol, 2 eq) in DCM (4 mL) was added DMSO (0.12 mL, 1.73 mmol, 4 eq) at −78 °C for 30 mins under degassed N_2_, then **25** (200 mg, 0.43 mmol, 1 eq) in DCM (4 mL) was added and the reaction mixture was stirred at −78 °C for 30 mins. Then Et_3_N (0.49 mL, 3.47 mmol, 8 eq) was added. The resulting reaction mixture was stirred at room temperature for 30 mins. The reaction mixture was diluted with water (10 mL) and washed with DCM (30 mL). The organic layer was dried over anhydrous Na_2_SO_4_ and concentrated under vacuum to afford **89** (170 mg, 85.39 %) as a pale yellow gummy liquid. This crude was used directly in the next step without further purification. LCMS: *m/z* 457.2 [M-H]^-^.

#### Step 10: Synthesis of (S)-1-methyl-N-(4-((2-(2-morpholinoethyl) piperidin-1-yl)sulfonyl) phenyl)-3-(trifluoromethyl)-1H-pyrazole-5-carboxamide **1**

To a stirred solution of **89** (170 mg, 0.37 mmol, 1 eq) in DCM (2 mL) was added morpholine (42 mg, 0.48 mmol, 1.3 eq) and sodium triacetoxyborohydride (141 mg, 0.66 mmol, 1.8 eq) at 0 °C. The resulting reaction mixture was stirred at room temperature for 16 h. The reaction mixture was diluted with water (50 mL) and extracted with DCM (100 mL). The combined organic layer was washed with brine (100 mL) dried over Na_2_SO_4_, filtered, and concentrated under vacuum to obtain crude. The crude was purified by combi flash column chromatography to afford **1** (32 mg, 16.2%) as a white solid. ¹H NMR: (400 MHz, DMSO-d_6_) δ = 10.72 (s, 1H), 7.97–7.92 (m, 2H), 7.83 (d, *J* = 8.9 Hz, 2H), 7.55 (s, 1H), 4.18 (s, 3H), 4.01–3.92 (m, 1H), 3.73–3.65 (m, 1H), 3.54 (t, *J* = 4.6 Hz, 4H), 3.06–2.96 (m, 1H), 2.33–2.19 (m, 6H), 1.73–1.58 (m, 2H), 1.53–1.36 (m, 4H), 1.31–1.22 (m, 1H), 1.13–1.00 (m, 1H) ppm. ¹³C NMR: (100 MHz, DMSO-d_6_) δ = 157.4, 141.8, 138.5 (q), 136.9, 136.3, 127.8, 120.2, 121.1 (q), 106.9, 66.1, 55.3, 53.3, 50.7, 40.2, 40.0, 26.8, 25.8, 24.0, 17.9 ppm. LCMS: 97.9% purity, *m/z* 530.3 [M+H]^+^, R_T_ 1.28 min (CORTECS UPLC C18 3 × 30 mm 1.6 μm; Mobile Phase: A: 0.05% TFA in H_2_O, B: 0.05% TFA in ACN; Flow rate: 0.85 mL/min; Column Oven Temp. 45 °C). HPLC: 96.4% purity, R_T_ 6.26 min (X-Select CSH C18 4.6 × 150 mm 5 μm; Mobile Phase: A – 0.1% TFA in H_2_O, B – Acetonitrile; Inj Volume: 5.0 μL; Flow Rate: 1.2 mL/min). Chiral HPLC: 95.6% purity, R_T_ 9.79 min (CHIRALPAK IG 250 × 4.6 mm 5 μm; Mobile phase: A – 60% 0.1% DEA in Hexane, B – 40% EtOH:MeOH (1:1); Flow rate: 1.0 mL/min). HRMS (ESI^+^): Calculated for C_23_H_31_F_3_N_5_O_4_S 530.2043; found 530.2031 [M+H]^+^.

### Synthesis of *N*-(4-((2-(2-((2-hydroxyethyl)amino)ethyl)piperidin-1-yl)sulfonyl)phenyl)-1-methyl-3-(trifluoromethyl)-1*H*-pyrazole-5-carboxamide (2)

#### Step 1: Synthesis of 1-methyl-N-(4-((2-(2-oxoethyl)piperidin-1-yl)sulfonyl)phenyl)-3-(trifluoromethyl)-1H-pyrazole-5-carboxamide

##### 90

To a solution of oxalyl chloride (109 mg, 0.86 mmol, 2 eq) in DCM (4 mL) was added dropwise DMSO (0.12 mL, 1.73 mmol, 4 eq) at −78°C for 30 mins under N_2_ then **100** (200 mg, 0.43 mmol, 1 eq) in DCM (4 mL) was added and stirred at −78 °C for another 30 mins, then Triethylamine (0.49 mL, 3.47 mmol, 8 eq) was added. The reaction mixture was stirred at room temperature for 30 mins. The reaction mixture was diluted with water (10 mL) and with DCM (30 mL). The organic layer was dried over anhydrous Na_2_SO_4_ and concentrated in *vacuo* to afford **90** (170 mg, 85%) as a pale yellow gummy liquid. The crude was used directly in the next step without further purification. LCMS: *m/z* 457.2 [M-H]^-^.

#### Step 2: Synthesis of N-(4-((2-(2-((2-((tert-butyldimethylsilyl)oxy)ethyl)amino) ethyl) piperidin-1-yl) sulfonyl)phenyl)-1-methyl-3-(trifluoromethyl)-1H-pyrazole-5-carboxamide

##### 91

To a stirred solution of **90** (120 mg, 0.26 mmol, 1 eq) in DCM (2 mL) was added 2-((*tert*-butyldimethylsilyl)oxy)ethan-1-amine (137 mg, 0.78 mmol, 3 eq) and sodium NaBH(OAc)_3_ (228 mg, 1.05 mmol, 4 eq) at room temperature. The reaction mixture was stirred at room temperature for 16 h. The reaction mass was diluted with aq.NaHCO3 (50 mL) and extracted by ethyl acetate (2 × 100 mL), the organic layer was concentrated under vacuum to get crude. The crude compound was purified by flash column chromatography over silica gel (100-200 mesh), by using as75% ethyl acetate in heptane to afford **91** (140 mg, 86.57%) as a white solid. LCMS: *m/z* 618.6 [M+H]^+^.

#### Step 3: Synthesis of N-(4-((2-(2-((2-hydroxyethyl)amino)ethyl)piperidin-1-yl)sulfonyl)phenyl)-1-methyl-3-(trifluoromethyl)-1H-pyrazole-5-carboxamide (2)

To a stirred solution of **91** (140 mg, 0.22 mmol, 1 eq) in THF (2 mL) was added TBAF (1M in THF) (0.45 mL, 0.45 mmol, 2 eq) at 0 °C. The reaction mixture was stirred at room temperature for 4 h. The reaction mass was diluted with water (50 mL) and extracted by dichloromethane (2 × 50 mL), the organic layer was dried over Na2SO4, filtered and concentrated under vacuum to get crude. The crude product was purified by flash column chromatography over silica gel (100-200 mesh), by using 5% MeOH in DCM to afford **2** (9.03 mg, 7.91% Yield) as white solid. ¹H NMR: (400 MHz, DMSO-d_6_) δ = 7.94 (d, *J* = 8.4 Hz, 2H) 7.86 (d, *J* = 8.8 Hz, 2H) 7.34 (s, 1H) 4.23 (s, 3H) 4.16–4.08 (m, 1H) 3.88–3.78 (m, 1H) 3.66 (t, *J* = 5.6 Hz, 2H) 3.15–3.05 (m, 1H) 2.78–2.60 (m, 4H) 2.09–1.98 (m, 1H) 1.66–1.51 (m, 2H) 1.50–1.34 (m, 4H) 1.21–1.08 (m, 1H) ppm. 3 protons are merged with solvent peak. LCMS: 98.7% purity; *m/z* 504.3 [M+H]^+^, R_T_ 1.23 min (CORTECS UPLC C18 3 × 30 mm 1.6 μm; Mobile Phase: A – 0.05% TFA in H_2_O, B – 0.05% TFA in ACN; Flow rate: 0.85 mL/min; Column temperature: 45 °C). HPLC: 98.3% purity, R_T_ 3.96 min (Bakerbond 1.8 μm C18 100 mm × 2.1 mm; Mobile Phase: A – 0.05% FA in H_2_O, B – 0.05% FA in ACN; Inj. Volume: 5.0 μL; Flow Rate: 0.5 mL/min; Column temperature: 40 °C).

### Synthesis of (*R*) and (*S*) *N*-(4-((2-((2-oxa-6-azaspiro[3.3]heptan-6-yl)methyl)piperidin-1-yl)sulfonyl)phenyl)-1-methyl-3-(trifluoromethyl)-1*H*-pyrazole-5-carboxamide (3 and 4)

#### Step 1: Synthesis of N-(4-((2-formylpiperidin-1-yl)sulfonyl)phenyl)-1-methyl-3-(trifluoro methyl)-1H-pyrazole-5-carboxamide

##### 92

To solution of oxalyl chloride (0.15 mL, 0.84 mmol, 1.5 eq) in DCM (5 mL) was added DMSO (0.06 mL, 0.84 mmol, 1.5 eq) at −78 °C. The reaction mixture was stirred for 30 mins, then **107** (250 mg, 0.56 mmol, 1 eq) in DCM (5mL) was added. The resulting reaction mixture was stirred for 30 min at −78 °C. Then triethylamine (0.5 mL, 3 mmol, 6.2 eq) was added and the reaction mixture was stirred at room temperature for 1 h. The progress of the reaction was monitored by TLC. The reaction mixture was diluted with DCM (30 mL) and washed with water (20 mL). The organic layer was separated and dried over sodium sulphate and concentrated to afford **92** (250 mg, 60.27 %) as a white solid. LC-MS: *m/z* 445.2 [M+H]^+^.

#### Step 2: Synthesis of (R) and (S) N-(4-((2-((2-oxa-6-azaspiro[3.3]heptan-6-yl)methyl)piperidin-1-yl)sulfonyl)phenyl)-1-methyl-3-(trifluoromethyl)-1H-pyrazole-5-carboxamide (3 and 4)

To a stirred solution of **92** (100 mg, 0.22 mmol, 1 eq) in DCM (3 mL) was added 2-oxa-6-azaspiro[3.3]heptane (65 mg, 0.64 mmol, 2.86 eq) and NaBH(OAc)_3_ (77 mg, 0.34 mmol, 1.55 eq) at room temperature. The reaction mixture was stirred at room temperature for 16 h. The reaction mixture was concentrated, diluted with ethyl acetate (20 mL) and washed with water (20 mL). The organic layer was separated, concentrated under vacuum to afford racemic compound, which was separated by SFC to afford compound **3** (4.2 mg) and **4** (6.4 mg). The absolute stereochemical configurations are unknown.

**3:** ¹H NMR: (400 MHz, DMSO-d_6_) δ = 10.72 (s, 1H) 7.94 (d, *J* = 9.2 Hz, 2H) 7.86 (d, *J* = 9.2 Hz, 2H) 7.55 (s, 1H) 4.57 (bs, 4H) 4.17 (s, 3H) 3.82–3.75 (m, 1H) 3.65–3.55 (m, 1H) 3.25–3.20 (m, 3H) 2.99–2.86 (m, 1H) 1.60–1.46 (m, 1H) 1.45–1.30 (m, 4H) 1.29–1.12 (m, 3H) 1.12–0.98 (m, 1H) ppm. LCMS: 98.0% purity; *m/z* 528.3 [M+H]^+^, R_T_ 1.24 min (CORTECS UPLC C18 3 × 30 mm 1.6 μm; Mobile Phase: A: 0.05% TFA in water, B: 0.05% TFA in ACN; Flow rate: 0.85 mL/min; Column temperature: 45 °C). HPLC: 98.8% purity, R_T_ 4.06 min (Bakerbond 1.8 μm C18 100 mm × 2.1 mm; Mobile Phase: A – 0.05% FA in water, B – 0.05% FA in acetonitrile; Inj. Volume: 5.0 μL; Flow Rate: 0.5 mL/min; Column temperature: 40 °C). Chiral HPLC: 100.0% purity, R_T_ 10.46 min (CHIRALCEL OX-H 250 × 4.6 mm 5 μm; Mobile Phase A: 0.1% isopropylamine in hexane, Mobile Phase B: EtOH:MeOH (1:1), A:B 50:50; Flow rate: 1 mL/min).

**4:** ¹H NMR: (400 MHz, DMSO-d_6_) δ = 10.72 (s, 1H) 7.94 (d, *J* = 9.2 Hz, 2H) 7.86 (d, *J* = 9.2 Hz, 2H) 7.55 (s, 1H) 4.56 (bs, 4H) 4.17 (s, 3H) 3.89–3.55 (m, 2H) 3.40–3.15 (m, 4H) 3.01–2.85 (m, 2H) 1.60–1.44 (m, 1H) 1.42–1.29 (m, 4H) 1.28–1.15 (m, 2H) ppm. LCMS: 97.9% purity; *m/z* 528.29 [M+H]^+^, R_T_ 1.24 min (CORTECS UPLC C18 3 × 30 mm 1.6 μm; Mobile Phase: A: 0.05% TFA in water, B: 0.05% TFA in ACN; Flow rate: 0.85 mL/min; Column temperature: 45 °C). HPLC: 98.4% purity, R_T_ 4.05 min (Bakerbond 1.8 μm C18 100 mm × 2.1 mm; Mobile Phase: A – 0.05% FA in water, B – 0.05% FA in acetonitrile; Inj. Volume: 5.0 μL; Flow Rate: 0.5 mL/min; Column temperature: 40 °C). Chiral HPLC: 100.0% purity, R_T_ 8.34 min (CHIRALCEL OX-H 250 × 4.6 mm 5 μm; Mobile Phase A: 0.1% isopropylamine in hexane, Mobile Phase B: EtOH:MeOH (1:1), A:B 50:50; Flow rate: 1 mL/min).

### Synthesis of (*R*) and (*S*) *N*-(4-((2-((dimethylamino)methyl)piperidin-1-yl)sulfonyl)phenyl)-1-methyl-3-(trifluoromethyl)-1*H*-pyrazole-5-carboxamide (5 and 6)

As described for the synthesis of **3** and **4**, using dimethylamine. Racemate was purified using prep-HPLC, followed by separation by SFC to afford **5** (7.0 mg) and **6** (6.0 mg). The absolute stereochemical configurations are unknown.

**5:** ¹H NMR: (400 MHz, DMSO-d_6_) δ = 10.71 (s, 1H) 7.94 (d, *J* = 8.8 Hz, 2H) 7.86 (d, *J* = 8.4 Hz, 2H) 7.55 (s, 1H) 4.18 (s, 3H) 4.14–3.95 (m, 1H) 3.70–3.58 (m, 1H) 3.05–2.90 (m, 2H) 2.25–2.05 (m, 6H) 1.60–1.58 (m, 1H) 1.50–1.30 (m, 4H) 1.12–0.98 (m, 2H) ppm. LCMS: 95.8% purity; *m/z* 474.2 [M+H]^+^, R_T_ 1.65 min (X-Select CSH C18 50 mm × 3.0 mm 2.5 μm; Mobile Phase A: 0.05% formic acid in water, Mobile Phase B: 0.05% formic acid in acetonitrile; Flow rate: 1 mL/min; Column temperature: 40 °C). HPLC: 99.0% purity, R_T_ 9.52 min (X-Select CSH C18 4.6 × 150 mm 5 μm; Mobile Phase: A – 5 mM ammonium bicarbonate in water, B – acetonitrile; Inj Volume: 5.0 μL; Flow Rate: 1.0 mL/min). Chiral HPLC: 100.0% purity, R_T_ 10.36 min (CHIRALPAK IK 250 × 4.6 mm 5 μm; Mobile Phase A: 0.1% isopropylamine in n-hexane, Mobile Phase B: EtOH:MeOH (1:1), A:B 80:20; Flow rate: 1 mL/min). HRMS (ESI^+^): Calculated for C_20_H_27_O_3_N_5_F_3_S_4_ 473.1708; found 474.1772 [M+H]^+^.

**6:** ¹H NMR: (400 MHz, DMSO-d_6_) δ = 10.71 (s, 1H) 7.94 (d, *J* = 8.8 Hz, 2H) 7.86 (d, *J* = 8.4 Hz, 2H) 7.55 (s, 1H) 4.18 (s, 3H) 4.14–3.95 (m, 1H) 3.70–3.58 (m, 1H) 3.05–2.90 (m, 1H) 2.30–2.02 (m, 6H) 1.68–1.52 (m, 1H) 1.98–1.31 (m, 3H) 1.30–0.95 (m, 4H) ppm. LCMS: 99.0% purity; *m/z* 474.4 [M+H]^+^, R_T_ 1.24 min (CORTECS UPLC C18 3 × 30 mm 1.6 μm; Mobile Phase A: 0.05% TFA in water, Mobile Phase B: 0.05% TFA in ACN; Flow rate: 0.85 mL/min; Column temperature: 45 °C). HPLC: 99.0% purity, R_T_ 9.52 min (X-Select CSH C18 4.6 × 150 mm 5 μm; Mobile Phase: A – 5 mM ammonium bicarbonate in water, B – acetonitrile; Inj Volume: 5.0 μL; Flow Rate: 1.0 mL/min). Chiral HPLC: 100.0% purity, R_T_ 8.82 min (CHIRALPAK IK 250 × 4.6 mm 5 μm; Mobile Phase A: 0.1% isopropylamine in n-hexane, Mobile Phase B: EtOH:MeOH (1:1), A:B 80:20; Flow rate: 1 mL/min). HRMS (ESI^+^): Calculated for C_20_H_27_O_3_N_5_F_3_S_4_ 473.1708; found 474.1773 [M+H]^+^.

### Synthesis of (*R*)-1-methyl-*N*-(4-((2-(2-morpholinoethyl)piperidin-1-yl)sulfonyl)phenyl)-3-(trifluoromethyl)-1*H*-pyrazole-5-carboxamide (7)

To a stirred solution of **90** (120 mg, 0.26 mmol) in DCE (5 mL) was added morpholine (0.027 g, 0.31 mmol) and catalytic AcOH at room temperature and stirred for 2 h. Sodium cyanoborohydride (30 mg, 0.52 mmol) was added to the reaction mixture and stirred for further 16 h. progress of The reaction mixture was diluted with water (20 mL) and extracted with EtOAc (2 x 20 ml). Combined organic layers were dried over Na_2_SO_4_ filtered and concentrated under reduced pressure. The crude product was purified by flash chromatography eluted with 80% EtOAc in heptane to obtain racemic compound (40 mg, 29%) as white solid, which was further purified by Chiral SFC (Column IG (20x250*mm,5u), Mobile phase-A: 0.1% DEA in n-Hexane, Mobile phase-B: EtOH-MeOH (1:1), Eluent A:B::60-40, Total Flow rate (mL/min) 42 ml/min) to afford **7** and **1**. The chiral HPLC retention time of a sample of **1** from the chiral synthesis previously described was used to confirm the configuration of **7**. ^1^H NMR (400 MHz, DMSO-d_6_) δ = 10.71 (s, 1H), 7.94 (d, *J* = 8.8 Hz, 2H), 7.86 - 7.80 (m, 2H), 7.55 (s, 1H), 4.18 (s, 3H), 4.01 - 3.95 (m, 1H), 3.73 - 3.64 (m, 1H), 3.59 - 3.52 (m, 4H), 3.01 (t, *J* = 13.1 Hz, 1H), 2.34 - 2.16 (m, 6H), 1.72 - 1.58 (m, 2H), 1.49 - 1.36 (m, 4H), 1.31 - 1.19 (m, 1H), 1.13 – 1.01 (m, 1H) ppm. LCMS: 97.7% purity; *m/z* 530.0 [M+H]^+^, R_T_ 2.25 min. Chiral HPLC: 99.2% purity, R_T_: 7.77 min (CHIRALPAK IG (250 x 4.6 mm,5 μm), Mobile phase-A: 60% 0.1% DEA in Hexane, Mobile phase-B: 40% EtOH:MeOH (1:1), Flow rate: 1.0 mL/min).

### Synthesis of 1-methyl-*N*-(4-((2-(2-(methylamino)ethyl)piperidin-1-yl)sulfonyl) phenyl)-3-(trifluoromethyl)-1*H*-pyrazole-5-carboxamide (8)

To a stirred solution of **90** (70 mg, 0.15 mmol, 1 eq) in Dichloromethane (1 mL) was added sodium triacetoxyborohydride (133 mg, 0.61 mmol, 4 eq) and methylamine HCl (30.9 mg, 0.45 mmol, 3 eq) was added at 0 °C. The reaction mixture was stirred at room temperature for 16 h. The reaction mixture was concentrated under vacuum to obtain crude. The crude was purified by combi flash column chromatography eluted with 15% methanol/dichloromethane to afford **8** (20 mg, 27.7%) as a white solid. ¹H NMR (400 MHz, DMSO-d₆) δ = 10.80 (br s, 1H), 8.50–8.42 (m, 1H), 7.99 (d, *J* = 8.6 Hz, 2H), 7.87 (d, *J* = 8.6 Hz, 2H), 7.59 (s, 1H), 4.18 (s, 3H), 4.03 (br s, 1H), 3.72 (d, *J* = 12.4 Hz, 1H), 3.05 (t, *J* = 13.2 Hz, 1H), 2.86 (t, *J* = 7.8 Hz, 2H), 2.57 (s, 3H), 2.14–2.01 (m, 1H), 1.73–1.62 (m, 1H), 1.39 (d, *J* = 9.8 Hz, 4H), 1.17 (d, *J* = 6.6 Hz, 1H), 1.03–0.89 (m, 1H) ppm. LCMS: 95% purity; *m/z* 474.3 [M+H]⁺, R_T_ 1.24 min (CORTECS UPLC C18 3 × 30 mm 1.6 μm; Mobile Phase: A: 0.05%

TFA in Water, B: 0.05% TFA in ACN; Flow rate: 0.850 mL/min; Column Oven Temp. 45 °C). HPLC: 96.0% purity; R_T_ 7.26 min (Baker bond 1.8 μm C18 100 mm × 2.1 mm; Mobile Phase A: 0.05% FA in Water, Mobile Phase B: 0.05% FA in Acetonitrile; Column Temperature: 40 °C; Flow Rate: 0.5 mL/min).

### Synthesis of *N*-[4-[[2-(2-aminoethyl)-1-piperidyl]sulfonyl]phenyl]-1-methyl-3-(trifluoromethyl)pyrazole-5-carboxamide (9)

#### Step 1: Synthesis of 2-(1-((4-(1-methyl-3-(trifluoromethyl)-1H-pyrazole-5-carboxamido) phenyl)sulfonyl)piperidin-2-yl)ethyl methanesulfonate

##### 93

To a stirred solution of 100 (50 mg, 0.10 mmol, 1 eq) in DCM (1 mL) was added triethylamine (0.06 mL, 0.43 mmol, 4 eq) and methanesulfonyl chloride (0.01 mL, 0.21 mmol, 2 eq) was added at 0 °C. The reaction mixture was stirred at room temperature for 16 h. The reaction mixture was washed with aq. NaHCO_3_ (25 mL) and extracted with ethyl acetate (2 X 25 mL). The combined organic layer was concentrated under vacuum to afford **93** (70 mg, crude). The crude was used directly in the next step without further purification. LCMS: *m/z* 539.0 [M+H]^+^.

#### Step 2: Synthesis of N-(4-((2-(2-aminoethyl)piperidin-1-yl)sulfonyl)phenyl)-1-methyl-3-(trifluoromethyl)-1H-pyrazole-5-carboxamide

##### 9

To a stirred solution of **93** (70 mg, 0.13 mmol, 1 eq) in DMF (2 mL) was added Ammonia (1 mL). The reaction mixture was stirred at 70 °C for 6 h. The reaction mixture was diluted with water (50 mL) and extracted with 10% methanol in DCM (100 mL). The organic layer was washed with water and the organic layer was concentrated *in vacuo* to obtain crude. The crude was purified by combi flash column chromatography eluted with 5% methanol/DCM to afford crude **9**. DCM (1 mL) was added followed by Triethylamine (0.02 mL, 0.17 mmol, 1.5 eq) and Di-tert-butyl dicarbonate (29.3 mg, 0.13 mmol, 1.1 eq) at 0 °C. The reaction mixture was stirred at room temperature for 16 h. The reaction mixture was diluted with aq. NaHCO_3_ (30 mL) and extracted with DCM (50 mL). The combined organic layer was concentrated *in vacuo* to obtain crude. The crude was purified by combi flash column chromatography eluted with 30% ethyl acetate in heptane to afford Boc-protected **9** as a white solid. This was dissolved in 1,4-Dioxane (7 mL) and 4 M Hydrochloric Acid in 1,4-Dioxane (4.8 mL) at 0 °C was added. The reaction mixture was stirred at room temperature for 2 h. The reaction mixture was diluted with aq. NaHCO_3_ (20 mL) and extracted with 10% methanol in DCM (50 mL). The combined organic layer was concentrated *in vacuo* to afford pure **9** (9 mg, 17%) as a white solid. ¹H NMR (400 MHz, DMSO-d₆) δ = 10.87–10.47 (m, 1H), 7.98–7.93 (m, 2H), 7.93–7.79 (m, 2H), 7.55 (s, 1H), 4.18 (s, 3H), 4.09–4.01 (m, 1H), 3.72–3.62 (m, 1H), 3.06–2.90 (m, 2H), 2.59–2.54 (m, 2H), 1.83–1.73 (m, 1H), 1.51–1.34 (m, 5H), 1.26 (s, 1H), 1.06–0.81 (m, 2H) ppm. LCMS: 95.0% purity; *m/z* 460.2 [M+H]⁺, R_T_ 1.24 min (CORTECS UPLC C18 3 × 30 mm 1.6 μm; Mobile Phase: A: 0.05% TFA in Water, B: 0.05% TFA in ACN; Flow rate: 0.850 mL/min; Column Oven Temp. 45 °C). HPLC: 92.4% purity; R_T_ 7.26 min (Baker bond 1.8 μm C18 100 mm × 2.1 mm; Mobile Phase A: 0.05% FA in Water, Mobile Phase B: 0.05% FA in Acetonitrile; Column Temperature: 40 °C; Flow Rate: 0.5 mL/min).

### Synthesis of (*R*) and (*S*) 1-methyl-*N*-(4-((2-(2-(oxetan-3-ylamino)ethyl)piperidin-1-yl)sulfonyl)phenyl)-3-(trifluoromethyl)-1*H*-pyrazole-5-carboxamide (10 and 11)

To a stirred solution of **90** (150 mg, 0.32 mmol, 1 eq) in DCM (2 mL) was added oxetan-3-amine (28.70 mg, 0.39 mmol, 1.2 eq) and Sodium Triacetoxyborohydride (286 mg, 1.30 mmol, 4 eq) was added at 0 °C. The reaction mixture was stirred at RT for 16 h. The reaction mixture was diluted with aq. NaHCO_3_ (50 mL) and extracted with DCM (100 mL). The combined organic layer was concentrated under vacuum to obtain crude. The crude was purified by combi flash column chromatography eluted with 5% methanol/DCM to afford racemate which was separated by SFC to afford **10** (12 mg) and 11 (18 mg). The absolute stereochemical configurations are unknown.

**10**: ¹H NMR (400 MHz, DMSO-d₆) δ = 10.72 (s, 1H), 7.98–7.92 (m, 2H), 7.87–7.82 (m, *J* = 8.9 Hz, 2H), 7.55 (s, 1H), 4.64–4.56 (m, 2H), 4.31 (d, *J* = 9.0 Hz, 2H), 4.18 (s, 3H), 4.05–3.98 (m, 1H), 3.86–3.78 (m, 1H), 3.72–3.64 (m, 1H), 3.05–2.95 (m, 1H), 2.43–2.37 (m, 2H), 1.79–1.67 (m, 1H), 1.52–1.33 (m, 6H), 1.29–1.22 (m, 1H), 1.08–0.96 (m, 1H) ppm. LCMS: 98.0% purity; *m/z* 516.3 [M+H]⁺, R_T_ 1.24 min (CORTECS UPLC C18 3 × 30 mm 1.6 μm; Mobile Phase: A: 0.05% TFA in Water, B: 0.05% TFA in ACN; Flow rate: 0.850 mL/min; Column Oven Temp. 45 °C). HPLC: 99.5% purity; R_T_ 4.03 min (Baker bond 1.8 μm C18 100 mm × 2.1 mm; Mobile Phase A: 0.05% FA in Water, Mobile Phase B: 0.05% FA in Acetonitrile; Column Temperature: 40 °C; Flow Rate: 0.5 mL/min). Chiral HPLC: 99.9% purity; R_T_ 8.72 min (CHIRALCEL OX-H (250 × 4.6 mm, 5 μm); Mobile Phase A: n-Hexane, Mobile Phase B: EtOH:MeOH (1:1); A/B: 50/50; Flow rate: 1.0 mL/min).

**11**: ¹H NMR (400 MHz, DMSO-d₆) δ = 10.73 (s, 1H), 7.99–7.93 (m, *J* = 8.8 Hz, 2H), 7.85 (d, *J* = 8.8 Hz, 2H), 7.55 (s, 1H), 4.64–4.58 (m, 2H), 4.35–4.28 (m, 2H), 4.18 (s, 3H), 4.06–3.98 (m, 1H), 3.87–3.81 (m, 1H), 3.72–3.64 (m, 1H), 3.05–2.96 (m, 1H), 2.44–2.39 (m, 2H), 1.80–1.70 (m, 1H), 1.53–1.32 (m, 6H), 1.27–1.19 (m, 1H), 1.06–0.97 (m, 1H) ppm. LCMS: 94.0% purity; *m/z* 516.3 [M+H]⁺, R_T_ 1.83 min (CORTECS UPLC C18 3 × 30 mm 1.6 μm; Mobile Phase: A: 0.05% TFA in Water, B: 0.05% TFA in ACN; Flow rate: 0.850 mL/min; Column Oven Temp. 45 °C). HPLC: 97.2% purity; R_T_ 4.03 min (Baker bond 1.8 μm C18 100 mm × 2.1 mm; Mobile Phase A: 0.05% FA in Water, Mobile Phase B: 0.05% FA in Acetonitrile; Column Temperature: 40 °C; Flow Rate: 0.5 mL/min). Chiral HPLC: 99.9% purity; R_T_ 7.19 min (CHIRALCEL OX-H (250 × 4.6 mm, 5 μm); Mobile Phase A: n-Hexane, Mobile Phase B: EtOH:MeOH (1:1); A/B: 50/50; Flow rate: 1.0 mL/min).

### Synthesis of 1-methyl-*N*-(4-((2-((4-methylpiperazin-1-yl)methyl)piperidin-1-yl)sulfonyl)phenyl)-3-(trifluoromethyl)-1*H*-pyrazole-5-carboxamide (12)

To a stirred solution of **92** (50 mg, 0.11 mmol, 1 eq) in DCM (3 mL) was added 1-methylpiperazine (35 mg, 0.33 mmol, 2.9 eq) and NaBH(OAc)_3_ (51 mg, 0.22 mmol, 2 eq) at room temperature. The reaction mixture was stirred at room temperature for 16 h. The reaction mixture was concentrated, diluted with ethyl acetate (20 mL) and washed with water (20 mL). The organic layer were separated dried over sodium sulphate and concentrated to afford the racemate (30 mg, 46%) which was separated by SFC to afford enantiomerically pure **12** (5.7 mg). The other enantiomer was also isolated, but was insufficiently pure for testing. The absolute stereochemical configurations are unknown. ¹H NMR (400 MHz, DMSO-d₆) δ = 10.74–10.67 (m, 1H), 7.96–7.93 (m, 2H), 7.90–7.87 (m, 2H), 7.55 (s, 1H), 4.18 (s, 3H), 4.13–4.05 (m, 1H), 3.64–3.55 (m, 1H), 3.01–2.91 (m, 1H), 2.44–2.39 (m, 3H), 2.34–2.24 (m, 5H), 2.19 (br s, 3H), 1.69–1.61 (m, 1H), 1.49–1.39 (m, 3H), 1.34 (d, *J* = 6.0 Hz, 1H), 1.27–1.19 (m, 2H), 1.15–1.05 (m, 1H) ppm. LCMS: *m/z* 529.4 [M+H]⁺, R_T_ 1.99 min (X-Select CSH C18 3.0 × 50 mm 2.5 μm; Mobile Phase A: 2.5 mM Ammonium Bicarbonate + 5% ACN, Mobile Phase B: 100% Acetonitrile; Flow rate: 1.0 mL/min; Column Temperature: 40 °C). HPLC: 99.2% purity; R_T_ 9.27 min (X-Select CSH C18 4.6 × 150 mm 5 μm; Mobile Phase A: 5 mM Ammonium Bicarbonate in Water, Mobile Phase B: Acetonitrile; Injection Volume: 5.0 µL; Flow Rate: 1.0 mL/min). Chiral HPLC: 100.0% purity; R_T_ 5.53 min (CHIRALPAK IK (250 × 4.6 mm, 5 μm); Mobile Phase A: 0.1% Isopropylamine in n-Hexane; Mobile Phase B: EtOH:MeOH (50:50), Flow rate: 1.00 mL/min).

### Synthesis of (*R*) and (*S*) 1-methyl-*N*-(4-((2-(morpholinomethyl)piperidin-1-yl)sulfonyl) phenyl)-3-(trifluoromethyl)-1*H*-pyrazole-5-carboxamide (13 and 14)

To a stirred solution of **92** (100 mg, 0.22 mmol, 1 eq) in DCM (3 mL) was added morpholine (67 mg, 0.74 mmol, 3.3 eq) and NaBH(OAc)_3_ (77 mg, 0.34 mmol, 1.5 eq) at room temperature. The reaction mixture was stirred at room temperature for 16 h. The reaction mixture was concentrated, diluted with ethyl acetate (20 mL) and washed with water (20 mL). The organic layer were separated, concentrated under vacuum to afford the racemate (50 mg, 42.2 %) which was separated by SFC to afford **13** (9.9 mg) and **14** (7.7 mg) as white solids. The absolute stereochemical configurations are unknown.

**13:** ¹H NMR (400 MHz, DMSO-d₆) δ = 10.71 (s, 1H), 7.96–7.93 (m, 2H), 7.90–7.86 (m, 2H), 7.56 (s, 1H), 4.18 (s, 3H), 4.15–4.07 (m, 1H), 3.65–3.57 (m, 1H), 3.55–3.50 (m, 4H), 3.03–2.93 (m, 1H), 2.42–2.26 (m, 6H), 1.67 (d, *J* = 12.9 Hz, 1H), 1.49–1.38 (m, 3H), 1.28–1.21 (m, 1H), 1.14–1.03 (m, 1H) ppm. LCMS: *m/z* 516.3 [M+H]⁺, R_T_ 2.16 min (X-Bridge BEH C18 50 × 3.0 mm 2.5 μm; Mobile Phase A: 2.5 mM Ammonium Bicarbonate in Water + 5% ACN, Mobile Phase B: 100% ACN; Flow rate: 1.0 mL/min; Column Temperature: 40 °C). HPLC: 97.7% purity; R_T_ 9.19 min (X-Select CSH C18 4.6 × 150 mm 5 μm; Mobile Phase A: 5 mM Ammonium Bicarbonate in Water, Mobile Phase B: Acetonitrile; Injection Volume: 5.0 µL; Flow Rate: 1.0 mL/min). Chiral HPLC: 100.0% purity; R_T_ 8.16 min (CHIRALPAK IG 250 × 4.6 mm 5 μm; Mobile Phase A: n-Hexane, Mobile Phase B: EtOH:MeOH (1:1); A/B: 50:50; Flow rate: 1 mL/min). HRMS (ESI⁺): Calculated for C₂₂H₂₉F₃N₅O₄S 516.1814; found 516.1876.

**14:** ¹H NMR (400 MHz, DMSO-d₆) δ = 10.74–10.67 (m, 1H), 7.96–7.92 (m, 2H), 7.90–7.86 (m, 2H), 7.55 (s, 1H), 4.18 (s, 3H), 4.15–4.06 (m, 1H), 3.65–3.57 (m, 1H), 3.53 (t, *J* = 4.4 Hz, 4H), 3.03–2.92 (m, 1H), 2.40–2.30 (m, 5H), 2.30–2.25 (m, 1H), 1.70–1.62 (m, 1H), 1.47–1.38 (m, 3H), 1.30–1.21 (m, 1H), 1.14–1.04 (m, 1H) ppm. LCMS: *m/z* 516.3 [M+H]⁺, R_T_ 2.17 min (X-Bridge BEH C18 50 × 3.0 mm 2.5 μm; Mobile Phase A: 2.5 mM Ammonium Bicarbonate in Water + 5% ACN, Mobile Phase B: 100% ACN; Flow rate: 1.0 mL/min; Column Temperature: 40 °C). HPLC: 98.4% purity; R_T_ 9.22 min (X-Select CSH C18 4.6 × 150 mm 5 μm; Mobile Phase A: 5 mM Ammonium Bicarbonate in Water, Mobile Phase B: Acetonitrile; Injection Volume: 5.0 µL; Flow Rate: 1.0 mL/min). Chiral HPLC: 100.0% purity; R_T_ 6.60 min (CHIRALPAK IG 250 × 4.6 mm 5 μm; Mobile Phase A: n-Hexane, Mobile Phase B: EtOH:MeOH (1:1); A/B: 50:50; Flow rate: 1 mL/min).

### Synthesis of (*R*) and (*S*) *N*-(4-((2-(2-(dimethylamino)ethyl)piperidin-1-yl)sulfonyl)phenyl)-1-methyl-3-(trifluoromethyl)-1*H*-pyrazole-5-carboxamide (15 and 16)

To a stirred solution of **90** (150 mg, 0.32 mmol, 1 eq) in DCM (2 mL) was added *N*-methyl methanamine (44 mg, 0.98 mmol, 3 eq) and sodium triacetoxyborohydride (286 mg, 1.30 mmol, 4 eq) at 0 °C. The reaction mixture was stirred at room temperature for 16 h. The reaction mixture was diluted with water (50 mL) and extracted with DCM (100 mL). The combined organic layer was washed with brine (100 mL), dried over Na_2_SO_4_, filtered, and concentrated under vacuum to get crude. The crude was purified by combi flash column chromatography eluted with 10% Methanol in DCM to afford the racemate (75 mg, 47%) which was separated by SFC to afford **15** (12 mg) and **16** (18 mg) as white solids. The absolute stereochemical configurations are unknown.

**15:** ¹H NMR (400 MHz, DMSO-d₆) δ = 10.71 (s, 1H), 7.95 (d, *J* = 9.0 Hz, 2H), 7.83 (d, *J* = 8.9 Hz, 2H), 7.55 (s, 1H), 4.18 (s, 3H), 3.99 (q, *J* = 6.4 Hz, 1H), 3.68 (dd, *J* = 2.7, 13.6 Hz, 1H), 3.05–2.96 (m, 1H), 2.21–2.10 (m, 2H), 2.08 (s, 6H), 1.61 (td, *J* = 7.8, 15.3 Hz, 2H), 1.48–1.34 (m, 4H), 1.27–1.20 (m, 1H), 1.10–1.01 (m, 1H) ppm. ¹³C NMR (400 MHz, DMSO-d₆) δ = 157.2, 141.8, 138.5 (q), 136.9, 136.4, 127.7, 121.1 (q), 120.2, 106.9, 56.1, 50.7, 45.2, 40.3, 40.0, 26.8, 23.9, 17.9 ppm. LCMS: 98.0% purity; *m/z* 488.3 [M+H]⁺, R_T_ 1.26 min (CORTECS UPLC C18 3 × 30 mm 1.6 µm; Mobile Phase: A: 0.05% TFA in Water, B: 0.05% TFA in ACN; Flow rate: 0.850 mL/min; Column Oven Temp. 45 °C). HPLC: 95.2% purity; R_T_ 4.12 min (Baker Bond 1.8 µm C18 100 mm × 2.1 mm; Mobile Phase A: 0.05% FA in Water, Mobile Phase B: 0.05% FA in Acetonitrile; Column Temperature: 40 °C; Flow Rate: 0.5 mL/min). Chiral HPLC: 98.0% purity; R_T_ 10.53 min (CHIRALPAK IK 250 × 4.6 mm 5 µm; Mobile Phase A: 0.1% Isopropylamine in n-Hexane, Mobile Phase B: EtOH:MeOH (1:1); A/B: 80:20; Flow rate: 1.0 mL/min). HRMS (ESI⁺): Calculated for C₂₁H₂₉F₃N₅O₃S 488.1938; found 488.1927 [M+H]^+^.

**16:** ¹H NMR (400 MHz, DMSO-d₆) δ = 10.71 (s, 1H), 7.97–7.93 (m, 2H), 7.83 (d, *J* = 9.0 Hz, 2H), 7.55 (s, 1H), 4.18 (s, 3H), 4.02–3.95 (m, 1H), 3.69 (dd, *J* = 2.9, 14.0 Hz, 1H), 3.06–2.96 (m, 1H), 2.24–2.12 (m, 2H), 2.10 (s, 6H), 1.68–1.55 (m, 2H), 1.48–1.34 (m, 4H), 1.28–1.22 (m, 1H), 1.11–1.01 (m, 1H) ppm. ¹³C NMR (400 MHz, DMSO-d₆) δ = 157.2, 141.8, 138.5 (q), 136.9, 136.4, 127.7, 121.1 (q), 120.2, 106.9, 56.1, 50.7, 45.1, 40.3, 26.8, 26.7, 23.9, 17.8 ppm. LCMS: 95.7% purity; *m/z* 488.4 [M+H]⁺, R_T_ 1.68 min (X-Select CSH C18 50 × 3.0 mm 2.5 μm; Mobile Phase A: 0.05% Formic Acid in Water, Mobile Phase B: 0.05% Formic Acid in Acetonitrile; Flow rate: 1.0 mL/min; Column Temperature: 40 °C). HPLC: 98.5% purity; R_T_ 4.09 min (Baker Bond 1.8 μm C18 100 mm × 2.1 mm; Mobile Phase A: 0.05% FA in Water, Mobile Phase B: 0.05% FA in Acetonitrile; Column Temperature: 40 °C; Flow Rate: 0.5 mL/min). Chiral HPLC: 100.0% purity; R_T_ 9.09 min (CHIRALPAK IK 250 × 4.6 mm 5 μm; Mobile Phase A: 0.1% Isopropylamine in n-Hexane, Mobile Phase B: EtOH:MeOH (1:1); A/B: 80:20; Flow rate: 1.0 mL/min). HRMS (ESI⁺): Calculated for C₂₁H₂₉F₃N₅O₃S 488.1938; found 488.1931 [M+H]^+^.

### Synthesis of (*R*) and (*S*) *N*-(4-((2-(2-(1,1-dioxidothiomorpholino)ethyl)piperidin-1-yl)sulfonyl)phenyl)-1-methyl-3-(trifluoromethyl)-1*H*-pyrazole-5-carboxamide (17 and 18)

To a stirred solution of **90** (150 mg, 0.32 mmol, 1 eq) in DCM (2 mL) was added 1,4-thiazinane 1,1-dioxide (88 mg, 0.65 mmol. 2 eq) and sodium triacetoxyborohydride (286 mg, 1.30 mmol, 4 eq) at 0 °C. The reaction mixture was stirred at room temperature for 16 h. The reaction mixture was washed with aq. NaHCO_3_ (50 mL) and extracted by DCM (100 mL) and organic layer was concentrated *in vacuo* to obtain crude. The crude was purified by combi flash column chromatography eluted with 5% methanol in DCM to afford the racemate (75 mg, 39%) which was separated by SFC to afford **17** (10 mg) and **18** (15 mg) as white solids. The absolute stereochemical configurations are unknown.

**17:** ¹H NMR (400 MHz, DMSO-d₆) δ = 10.72 (br s, 1H), 7.97–7.92 (m, 2H), 7.84 (d, *J* = 8.9 Hz, 2H), 7.54 (s, 1H), 4.18 (s, 3H), 4.03–3.95 (m, 1H), 3.73–3.65 (m, 1H), 3.08–2.97 (m, 5H), 2.86–2.81 (m, 4H), 2.40 (t, *J* = 6.9 Hz, 2H), 1.72–1.53 (m, 2H), 1.49–1.35 (m, 4H), 1.30–1.18 (m, 1H), 1.09–1.00 (m, 1H) ppm. ¹³C NMR (100 MHz, DMSO-d₆) δ = 157.2, 141.9, 138.5 (q), 137.0, 136.2, 127.8, 121.1 (q), 120.3, 119.8, 106.9, 52.6, 50.6, 50.3, 40.3, 40.0, 26.9, 26.5, 23.9, 17.9 ppm. LCMS: 97.2% purity; *m/z* 578.3 [M+H]⁺, R_T_ 1.27 min (CORTECS UPLC C18 3 × 30 mm 1.6 µm; Mobile Phase: A: 0.05% TFA in Water, B: 0.05% TFA in ACN; Flow rate: 0.850 mL/min; Column Oven Temp. 45 °C). HPLC: 98.7% purity; R_T_ 4.87 min (Baker Bond 1.8 µm C18 100 mm × 2.1 mm; Mobile Phase A: 0.05% FA in Water, Mobile Phase B: 0.05% FA in Acetonitrile; Column Temperature: 40 °C; Flow Rate: 0.5 mL/min). Chiral HPLC: 100.0% purity; R_T_ 8.94 min (CHIRALPAK IG 250 × 4.6 mm 5 µm; Mobile Phase A: MeOH (100%); Flow rate: 1.0 mL/min). HRMS (ESI⁺): Calculated for C₂₃H₃₁F₃N₅O₅S₂ 578.1713; found 578.1701 [M+H]⁺.

**18:** ¹H NMR (400 MHz, DMSO-d₆) δ = 10.71 (s, 1H), 7.98–7.92 (m, 2H), 7.89–7.81 (m, 2H), 7.55 (s, 1H), 4.18 (s, 3H), 4.05–3.95 (m, 1H), 3.73–3.65 (m, 1H), 3.09–2.97 (m, 5H), 2.86–2.79 (m, 4H), 2.40 (t, *J* = 7.1 Hz, 2H), 1.74–1.65 (m, 1H), 1.61–1.54 (m, 1H), 1.49–1.35 (m, 4H), 1.29–1.24 (m, 1H), 1.09–1.00 (m, 1H), 0.86 (s, 1H) ppm. ¹³C NMR (100 MHz, DMSO-d₆) δ = 157.2, 141.8, 138.9 (q), 136.9, 136.3, 127.8, 122.4 (q), 120.3, 119.8, 106.9, 52.6, 50.6, 50.3, 40.3, 40.0, 26.9, 26.5, 23.9, 17.9 ppm. LCMS: 99.3% purity; *m/z* 578.3 [M+H]⁺, R_T_ 1.27 min (CORTECS UPLC C18 3 × 30 mm 1.6 µm; Mobile Phase: A: 0.05% TFA in Water, B: 0.05% TFA in ACN; Flow rate: 0.850 mL/min; Column Oven Temp. 45 °C). HPLC: 99.9% purity; R_T_ 4.87 min (Baker Bond 1.8 µm C18 100 mm × 2.1 mm; Mobile Phase A: 0.05% FA in Water, Mobile Phase B: 0.05% FA in Acetonitrile; Column Temperature: 40 °C; Flow Rate: 0.5 mL/min). Chiral HPLC: 100.0% purity; R_T_ 6.25 min (CHIRALPAK IG 250 × 4.6 mm 5 µm; Mobile Phase A: MeOH (100%); Flow rate: 1.0 mL/min). HRMS (ESI⁺): Calculated for C₂₃H₃₁F₃N₅O₅S₂ 578.1713; found 578.1702 [M+H]⁺.

### Synthesis of (*R*) and (*S*) *N*-(4-((2-(2-((2-methoxyethyl)amino)ethyl)piperidin-1-yl)sulfonyl)phenyl)-1-methyl-3-(trifluoromethyl)-1*H*-pyrazole-5-carboxamide (19 and 20)

To a stirred solution of **90** (150 mg, 0.32 mmol, 1 eq) in DCM (2 mL) was added 2-methoxyethanamine (49 mg, 0.65 mmol, 2 eq) and sodium triacetoxyborohydride (286 mg, 1.30 mmol, 4 eq) was added at 0 °C. The reaction mixture was stirred at room temperature for 16 h. The reaction mixture was washed with aq.NaHCO_3_ (50 mL) and extracted by DCM (100 mL), organic layer was concentrated *in vacuo* to obtain crude. The crude was purified by combi flash column chromatography eluted with 5% methanol in DCM to afford the racemate (80 mg, 47%) which was separated by SFC to afford **19** (9 mg) and **20** (11 mg) as white solids. The absolute stereochemical configurations are unknown.

**19:** ¹H NMR (400 MHz, DMSO-d₆) δ = 10.71 (s, 1H), 7.97–7.93 (m, 2H), 7.84 (d, *J* = 8.9 Hz, 2H), 7.55 (s, 1H), 4.18 (s, 3H), 4.06–3.97 (m, 1H), 3.73–3.63 (m, 1H), 3.37 (t, *J* = 5.6 Hz, 2H), 3.24 (s, 3H), 3.05–2.95 (m, 1H), 2.64 (t, *J* = 5.6 Hz, 2H), 2.54–2.52 (m, 1H), 1.79–1.68 (m, 1H), 1.57–1.36 (m, 5H), 1.24 (s, 2H), 1.08–0.96 (m, 1H), 0.86 (dt, *J* = 3.4, 6.6 Hz, 1H) ppm. LCMS: 98.0% purity; *m/z* 518.3 [M+H]⁺, R_T_ 1.26 min (CORTECS UPLC C18 3 × 30 mm 1.6 µm; Mobile Phase: A: 0.05% TFA in Water, B: 0.05% TFA in ACN; Flow rate: 0.850 mL/min; Column Oven Temp. 45 °C). HPLC: 99.6% purity; R_T_ 4.18 min (Baker Bond 1.8 µm C18 100 mm × 2.1 mm; Mobile Phase A: 0.05% FA in Water, Mobile Phase B: 0.05% FA in Acetonitrile; Column Temperature: 40 °C; Flow Rate: 0.5 mL/min). Chiral HPLC: 99.8% purity; R_T_ 15.19 min (CHIRALPAK IH 250 × 4.6 mm 5 µm; Mobile Phase A: 0.1% Isopropylamine in n-Hexane, Mobile Phase B: EtOH; A/B: 90:10; Flow rate: 1.0 mL/min)

**20:** ¹H NMR (400 MHz, DMSO-d₆) δ = 10.72 (s, 1H), 7.97–7.93 (m, 2H), 7.84 (d, *J* = 8.8 Hz, 2H), 7.55 (s, 1H), 4.18 (s, 4H), 4.06–3.96 (m, 1H), 3.72–3.64 (m, 1H), 3.25 (s, 3H), 3.06–2.96 (m, 1H), 2.71–2.63 (m, 3H), 1.83–1.71 (m, 1H), 1.60–1.34 (m, 6H), 1.28–1.19 (m, 2H), 1.09–0.95 (m, 1H), 0.90– 0.80 (m, 1H) ppm. LCMS: 99.0% purity; *m/z* 518.3 [M+H]⁺, R_T_ 1.26 min (CORTECS UPLC C18 3 ×30 mm 1.6 µm; Mobile Phase: A: 0.05% TFA in Water, B: 0.05% TFA in ACN; Flow rate: 0.850 mL/min; Column Oven Temp. 45 °C). HPLC: 99.8% purity; R_T_ 4.18 min (Baker Bond 1.8 µm C18 100 mm × 2.1 mm; Mobile Phase A: 0.05% FA in Water, Mobile Phase B: 0.05% FA in Acetonitrile; Column Temperature: 40 °C; Flow Rate: 0.5 mL/min). Chiral HPLC: 100.0% purity; R_T_ 13.27 min (CHIRALPAK IH 250 × 4.6 mm 5 µm; Mobile Phase A: 0.1% Isopropylamine in n-Hexane, Mobile Phase B: EtOH; A/B: 90:10; Flow rate: 1.0 mL/min).

### Synthesis of (*R*) and (*S*) *N*-(4-((2-(2-(2-oxa-6-azaspiro[3.3]heptan-6-yl)ethyl)piperidin-1-yl)sulfonyl)phenyl)-1-methyl-3-(trifluoromethyl)-1*H*-pyrazole-5-carboxamide (21 and 22)

To a stirred solution of **90** (120 mg, 0.26 mmol, 1 eq) in DCM (2 mL) was added 2-oxa-6-azaspiro[3.3]heptane (39 mg, 0.39 mmol, 1.5 eq) and sodium triacetoxyborohydride (68 mg, 0.31 mmol, 1.2 eq) at 0 °C. The reaction mixture was stirred at room temperature for 16 h. The progress of the reaction was monitored by TLC (50% Ethyl Acetate in heptane). After completion, the reaction mixture was diluted with water (50 mL) and extracted with DCM (100 mL). The organic layer was washed with brine (100 mL), dried over Na_2_SO_4_, filtered, and concentrated under vacuum to obtain crude. The crude was purified by combi flash column chromatography eluted with 10% Methanol in DCM to afford the racemate (70 mg, 49%) which was separated by SFC to afford **21** (7 mg) and **22** (9 mg) as white solids. The absolute stereochemical configurations are unknown.

**21:** ¹H NMR (400 MHz, DMSO-d₆) δ = 10.73 (s, 1H), 7.95 (d, *J* = 8.9 Hz, 2H), 7.83 (d, *J* = 8.8 Hz, 2H), 7.56 (s, 1H), 4.58 (s, 4H), 4.18 (s, 3H), 3.97–3.90 (m, 1H), 3.70–3.63 (m, 1H), 3.19 (br s, 4H), 3.02–2.93 (m, 1H), 2.22 (br s, 2H), 1.46–1.37 (m, 5H), 1.28 (d, *J* = 4.2 Hz, 1H), 1.09–1.00 (m, 1H), 0.86 (t, *J* = 6.8 Hz, 1H) ppm. LCMS: 99.0% purity; *m/z* 542.3 [M+H]⁺, R_T_ 1.25 min (CORTECS UPLC C18 3 ×30 mm 1.6 µm; Mobile Phase: A: 0.05% TFA in Water, B: 0.05% TFA in ACN; Flow rate: 0.850 mL/min; Column Oven Temp. 45 °C). HPLC: 99.0% purity; R_T_ 4.20 min (Baker Bond 1.8 µm C18 100 mm × 2.1 mm; Mobile Phase A: 0.05% FA in Water, Mobile Phase B: 0.05% FA in Acetonitrile; Column Temperature: 40 °C; Flow Rate: 0.5 mL/min). Chiral HPLC: 99.6% purity; R_T_ 7.04 min (CHIRALPAK IH 250 × 4.6 mm 5 µm; Mobile Phase A: 0.1% Isopropylamine in Hexane, Mobile Phase B: EtOH/MeOH; A/B: 70:30; Flow rate: 1.0 mL/min).

**22:** ¹H NMR (400 MHz, DMSO-d₆) δ = 10.75–10.69 (m, 1H), 7.95 (d, *J* = 8.8 Hz, 2H), 7.82 (d, *J* = 8.8 Hz, 2H), 7.55 (s, 1H), 4.57 (s, 4H), 4.18 (s, 3H), 3.96–3.89 (m, 1H), 3.70–3.63 (m, 1H), 3.16 (s, 4H), 3.00–2.91 (m, 1H), 2.69–2.65 (m, 1H), 2.35–2.30 (m, 1H), 2.23–2.16 (m, 2H), 1.44–1.37 (m, 4H), 1.26–1.21 (m, 1H), 1.09–0.99 (m, 1H) ppm. LCMS: 99.0% purity; *m/z* 542.3 [M+H]⁺, R_T_ 1.25 min (CORTECS UPLC C18 3 × 30 mm 1.6 µm; Mobile Phase: A: 0.05% TFA in Water, B: 0.05% TFA in ACN; Flow rate: 0.850 mL/min; Column Oven Temp. 45 °C). HPLC: 99.3% purity; R_T_ 4.18 min (Baker Bond 1.8 µm C18 100 mm × 2.1 mm; Mobile Phase A: 0.05% FA in Water, Mobile Phase B: 0.05% FA in Acetonitrile; Column Temperature: 40 °C; Flow Rate: 0.5 mL/min). Chiral HPLC: 100.0% purity; R_T_ 5.74 min (CHIRALPAK IH 250 × 4.6 mm 5 µm; Mobile Phase A: 0.1% Isopropylamine in Hexane, Mobile Phase B: EtOH:MeOH; A/B: 70:30; Flow rate: 1.0 mL/min).

### Synthesis of (*R*) and (*S*) 1-methyl-*N*-(4-((2-(2-(4-methylpiperazin-1-yl)ethyl)piperidin-1-yl)sulfonyl)phenyl)-3-(trifluoromethyl)-1*H*-pyrazole-5-carboxamide (23 and 24)

To a stirred solution of **90** (120 mg, 0.26 mmol, 1 eq) in DCM (2 mL) was added 1-methylpiperazine (39 mg, 0.39 mmol, 1.5) and sodium triacetoxyborohydride (68 mg, 0.31 mmol, 1.2 eq) at 0 °C. The reaction mixture was stirred at room temperature for 16 h. The reaction mixture was diluted with water (50 mL) and extracted by DCM (100 mL). The combined organic layer was washed with brine (100 mL), dried over Na_2_SO_4_, filtered, and concentrated under vacuum to obtain crude. The crude was purified by combi flash column chromatography eluted with 10% Methanol in DCM to afford the racemate which was separated by SFC to afford **23** (8 mg) and **24** (7 mg) as white solids. The absolute stereochemical configurations are unknown.

**23:** ¹H NMR (400 MHz, DMSO-d₆) δ = 10.71 (s, 1H), 7.94 (d, *J* = 8.8 Hz, 2H), 7.82 (d, *J* = 8.8 Hz, 2H), 7.55 (s, 1H), 4.18 (s, 3H), 3.98–3.92 (m, 1H), 3.72–3.64 (m, 1H), 3.05–2.95 (m, 1H), 2.33–2.25 (m, 4H), 2.23–2.21 (m, 1H), 2.20–2.15 (m, 2H), 2.13 (s, 3H), 1.61 (td, *J* = 6.6, 13.8 Hz, 2H), 1.52–1.34 (m, 4H), 1.31–1.17 (m, 3H), 1.12–1.02 (m, 1H), 0.89–0.82 (m, 1H) ppm.¹³C NMR (400 MHz, DMSO-d₆) δ = 157.2, 141.8, 138.5 (q), 136.9, 136.3, 127.7, 122.4 (q), 120.2, 119.7 106.9, 54.9, 54.7, 52.7, 50.8, 45.7, 40.1, 26.8, 26.1, 24.0, 17.9 ppm. LCMS: 98.0% purity; *m/z* 543.3 [M+H]⁺, R_T_ 1.17 min (CORTECS UPLC C18 3 × 30 mm 1.6 µm; Mobile Phase: A: 0.05% TFA in Water, B: 0.05% TFA in ACN; Flow rate: 0.850 mL/min; Column Oven Temp. 45 °C). HPLC: 99.0% purity; R_T_ 3.95 min (Baker Bond 1.8 µm C18 100 mm × 2.1 mm; Mobile Phase A: 0.05% FA in Water, Mobile Phase B: 0.05% FA in Acetonitrile; Column Temperature: 40 °C; Flow Rate: 0.5 mL/min). Chiral HPLC: 100.0% purity; R_T_ 10.43 min (CHIRALPAK IK 250 × 4.6 mm 5 µm; Mobile Phase A: 0.1% Isopropylamine in Hexane, Mobile Phase B: EtOH:MeOH; A/B: 70:30; Flow rate: 2.0 mL/min). HRMS (ESI⁺): Calculated for C_24_H_34_F_3_N_6_O_3_S 543.2360; found 543.2346 [M+H]⁺.

**24:** ¹H NMR (400 MHz, DMSO-d₆) δ = 10.71 (s, 1H), 7.94 (d, *J* = 8.8 Hz, 2H), 7.82 (d, *J* = 8.8 Hz, 2H), 7.55 (s, 1H), 4.18 (s, 3H), 3.99–3.91 (m, 1H), 3.72–3.65 (m, 1H), 3.05–2.95 (m, 1H), 2.48–2.43 (m, 1H), 2.33–2.22 (m, 5H), 2.20–2.15 (m, 2H), 2.13 (s, 3H), 1.61 (td, *J* = 6.6, 13.8 Hz, 2H), 1.48–1.33 (m, 4H), 1.30–1.22 (m, 2H), 1.12–1.01 (m, 1H), 0.89–0.83 (m, 1H) ppm. ¹³C NMR (400 MHz, DMSO-d₆) δ = 157.2, 141.8, 138.5 (q), 136.9, 136.3, 127.7, 122.4 (q), 120.2, 119.7 106.9, 54.9, 54.7, 52.7, 50.8, 45.7, 40.1, 26.8, 26.1, 24.0, 17.9 ppm. LCMS: 99.0% purity; *m/z* 543.4 [M+H]⁺, R_T_ 1.17 min (CORTECS UPLC C18 3 × 30 mm 1.6 µm; Mobile Phase: A: 0.05% TFA in Water, B: 0.05% TFA in ACN; Flow rate: 0.850 mL/min; Column Oven Temp. 45 °C). HPLC: 99.5% purity; R_T_ 3.96 min (Baker Bond 1.8 µm C18 100 mm × 2.1 mm; Mobile Phase A: 0.05% FA in Water, Mobile Phase B: 0.05% FA in Acetonitrile; Column Temperature: 40 °C; Flow Rate: 0.5 mL/min). Chiral HPLC: 100.0% purity; R_T_ 8.29 min (CHIRALPAK IK 250 × 4.6 mm 5 µm; Mobile Phase A: 0.1% Isopropylamine in Hexane, Mobile Phase B: EtOH:MeOH; A/B: 70:30; Flow rate: 2.0 mL/min). HRMS (ESI⁺): Calculated for C_24_H_34_F_3_N_6_O_3_S 543.2360; found 543.2346 [M+H]⁺.

### Synthesis of (*R*) and (*S*) *N*-(4-((2-(2-hydroxyethyl)piperidin-1-yl)sulfonyl)phenyl)-1-methyl-3-(trifluoromethyl)-1*H*-pyrazole-5-carboxamide (25 and 26)

#### Step 1: Synthesis of benzyl 2-(2-hydroxyethyl)piperidine-1-carboxylate

##### 94

To a stirred solution of 2-(piperidin-2-yl)ethan-1-ol (10 g, 77.3 mmol, 1 eq) and Sodium bicarbonate (19.5 g, 232 mmol, 3 eq) in Acetone (100 mL) and Water (100 mL) was added benzyl chloro formate (16.1 g, 92.8 mmol, 1.2 eq) at 0 °C. Reaction mixture was stirred at room temperature for 16 h. The reaction mixture was diluted with water (500 mL), then extracted with Ethyl Acetate (2 x 500 mL) and washed with brine (500 mL). The organic layer was dried over Na_2_SO_4_, filtered and concentrated under vacuum to afford **94** (20 g, 98 %) as colourless liquid. The crude was used directly in the next step without further purification. LCMS: *m/z* 264.2 [M+H]^+^.

#### Step 2: Synthesis of benzyl 2-(2-((tert-butyldimethylsilyl)oxy)ethyl)piperidine-1-carboxylate

##### 95

To a stirred solution of **94** (15 g, 56.9 mmol) in DMF (150 mL) was added Imidazole (9.79 g, 142.4 mmol, 2.5 eq) and tert-butyl dimethyl chlorosilane (10.6 g, 68.3 mmol, 1.2 eq) at 0 °C. Reaction mixture was stirred at room temperature for 16 h. The reaction mixture was diluted with water (200 mL), then extracted with heptane (2 x 500 mL). The combined organic layer was dried over Na_2_SO_4_, filtered and concentrated under vacuum to afford **95** (4.1 g, 89 %) as a colourless liquid. The crude was used directly in the next step without further purification. LCMS: *m/z* 378.1 [M+H]^+^.

#### Step 3: Synthesis of 2-(2-((tert-butyldimethylsilyl)oxy)ethyl)piperidine

##### 96

To a stirred solution of **95** (20 g, 52.9 mmol, 1 eq) in Ethanol (200 mL) was added 10% Palladium (7.36 g, 68.8 mmol, 1.3 eq). The reaction mixture was stirred at room temperature for 16 h under H_2_ (50 psi). The reaction mixture extracted with EtOAc (100 mL), filtrate was dried over Na_2_SO_4_ concentrated under reduced pressure to afford 96 (13 g, 29 %) as a colourless oil. The crude product was directly used in the next step without further purification. LCMS: *m/z* 244.2 [M+H]^+^.

#### Step 4: Synthesis of 2-(2-((tert-butyldimethylsilyl)oxy)ethyl)-1-((4-nitrophenyl)sulfonyl) piperidine

##### 97

To a stirred solution of **96** (500 mg, 2.05 mmol, 1 eq) in DCM (5 mL) was added N, N-Diisopropylethylamine (1.08 mL, 6.16 mmol, 3 eq) and 4-nitrobenzenesulfonyl chloride **(5)** (682 mg, 3.08 mmol, 1.5 eq) at 0 °C then the reaction mixture was stirred at room temperature for 16 h. The reaction mixture was concentrated under vacuum to obtain crude. The crude was purified by combi flash column chromatography pure fractions was concentrated to afford **97** (450 mg, 51%). ^1^H NMR (400 MHz, DMSO-d_6_) δ = 8.40 (d, *J* = 7.0 Hz, 2H), 8.07 (d, *J* = 7.5 Hz, 2H), 4.12 (d, *J* = 5.4 Hz, 1H), 3.73 (d, *J* = 13.3 Hz, 1H), 3.51 (d, *J* = 5.8 Hz, 2H), 3.05 (t, *J* = 13.7 Hz, 1H), 2.47 - 2.42 (m, 1H), 1.74 - 1.65 (m, 2H), 1.55 - 1.38 (m, 3H), 1.32 - 1.23 (m, 1H), 1.08 (d, *J* = 12.9 Hz, 1H), 0.85 (s, 9H), 0.01 (s, 6H) ppm. LCMS: *m/z* 429.2 [M+H]^+^.

#### Step 5: Synthesis of 4-((2-(2-((tert-butyldimethylsilyl)oxy)ethyl)piperidin-1-yl)sulfonyl)aniline

##### 98

To a stirred solution of **97** (450 mg, 1.05 mmol, 1 eq) in Ethanol (5 mL) was added 10% Palladium (135 mg, 1.26 mmol, 1.2 eq). The reaction mixture was stirred at room temperature for 16 h under H_2_ (40 psi). The reaction mixture was concentrated under vacuum to afford **98** (300 mg, 84 %) as a colourless semisolid. The crude was used directly in the next step without further purification. LCMS: *m/z* 399.0 [M+H]^+^.

#### Step-6: Synthesis of N-(4-((2-(2-((tert-butyldimethylsilyl)oxy)ethyl)piperidin-1-yl)sulfonyl)phenyl)-1-methyl-3-(trifluoromethyl)-1H-pyrazole-5-carboxamide

##### 99

To a stirred solution of **98** (100 mg, 0.25 mmol, 1 eq) and **82** (63 mg, 0.32 mmol, 1.3 eq) in pyridine (1 mL) was added phosphoryl chloride (0.069 mL, 0.75 mmol, 3 eq) at 0 °C. The reaction mixture was stirred at room temperature for 16 h. The reaction mass was diluted with water (30 mL) and extracted by ethyl acetate (100 mL), the organic layer was dried over Na_2_SO_4_, filtered and concentrated under vacuum to obtain crude. The crude was purified by combi flash column chromatography eluted with 30% EtOAc/Heptane to afford **99** (140 mg, 97 %) as colourless semisolid. LCMS: *m/z* 575.2 [M+H]^+^.

#### Step 7: Synthesis of racemic, (R) and (S) N-(4-((2-(2-hydroxyethyl)piperidin-1-yl)sulfonyl)phenyl)-1-methyl-3-(trifluoromethyl)-1H-pyrazole-5-carboxamide (25 and 26)

##### 100

To a stirred solution of **99** (140 mg, 0.24 mmol, 1 eq) in THF (5 mL) was added TBAF (1.0 mol/L) in THF (0.37 mL, 0.36 mmol, 1.5 eq) at 0 °C. The reaction mixture was stirred at room temperature for 4 h. The reaction mixture was diluted with water (30 mL) and extracted by ethyl acetate (100 mL), the organic layer was dried over Na_2_SO_4_, filtered and concentrated under vacuum to get crude. The crude product was purified by combi flash column chromatography eluted using 30% EtOAc/Heptane to afford racemic intermediate **100** (50 mg, 44%) which was separated by SFC to afford **25** (5.1 mg) and **26** (7.7 mg) as white solids. Co-elution experiments under chiral HPLC conditions using a sample of **25** produced as an intermediate in the synthesis of **1** was used to assign stereochemistry.

**25:** ¹H NMR (400 MHz, DMSO-d₆) δ = 10.71 (s, 1H), 7.95 (d, *J* = 8.8 Hz, 2H), 7.82 (d, *J* = 8.8 Hz, 2H), 7.55 (s, 1H), 4.42 (t, *J* = 5.1 Hz, 1H), 4.18 (s, 3H), 4.10–4.05 (m, 1H), 3.68–3.64 (m, 1H), 3.39–3.34 (m, 2H), 3.01–2.95 (m, 1H), 1.69–1.60 (m, 2H), 1.47–1.41 (m, 4H), 1.28–1.23 (m, 1H), 1.10–1.05 (m, 1H) ppm. ¹³C NMR: (100 MHz, DMSO-d_6_) δ = 157.2, 141.7, 138.5 (q), 136.9, 136.3, 127.7, 122.4, 120.0 (q), 106.9, 58.1, 49.7, 32.1, 26.9, 24.0, 17.9 ppm. LCMS: 99.4% purity; *m/z* 461.2 [M+H]⁺, R_T_ 1.82 min (CORTECS C18 3 × 30 mm 1.6 µm; Mobile Phase: A: 0.05% FA in Water, B: 0.05% FA in ACN; Flow rate: 0.85 mL/min (gradient); Column Temperature: 45 °C). HPLC: 99.6% purity; R_T_ 6.09 min (YMC Triart C18 1.9 µm 100 mm × 2.1 mm; Mobile Phase A: 0.05% FA in Water, Mobile Phase B: 0.05% FA in ACN; Flow rate: 0.5 mL/min; Column Oven Temp. 50 °C). Chiral HPLC: 100.0% purity; R_T_ 8.99 min (CHIRALPAK IG 250 × 4.6 mm 5 µm; Mobile Phase A: 0.1% Isopropylamine in n-Hexane, Mobile Phase B: ACN; A/B: 70:30; Flow rate: 1.0 mL/min). HRMS (ESI⁺): Calculated for C₁₉H₂₄O₄N₄F₃S 461.1465; found 461.1457

**26:** ¹H NMR (400 MHz, DMSO-d₆) δ = 10.71 (s, 1H), 7.95 (d, *J* = 8.8 Hz, 2H), 7.83 (d, *J* = 8.8 Hz, 2H), 7.54 (s, 1H), 4.42 (t, *J* = 5.1 Hz, 1H), 4.18 (s, 3H), 4.10–4.05 (m, 1H), 3.68–3.64 (m, 1H), 3.39–3.34 (m, 2H), 3.01–2.95 (m, 1H), 1.69–1.60 (m, 2H), 1.47–1.41 (m, 4H), 1.28–1.23 (m, 1H), 1.10–1.05 (m, 1H) ppm. ¹³C NMR: (100 MHz, DMSO-d_6_) δ = 157.2, 141.7, 138.5 (q), 136.9, 136.3, 127.7, 122.4, 120.0 (q), 106.9, 58.1, 49.7, 32.1, 26.9, 24.0, 17.9 ppm. LCMS: 93.0% purity; *m/z* 461.2 [M+H]⁺, R_T_ 1.83 min (CORTECS C18 3 × 30 mm 1.6 µm; Mobile Phase: A: 0.05% FA in Water, B: 0.05% FA in ACN; Flow rate: 0.85 mL/min (gradient); Column Temperature: 45 °C). HPLC: 93.0% purity; R_T_ 6.09 min (YMC Triart C18 1.9 µm 100 mm × 2.1 mm; Mobile Phase A: 0.05% FA in Water, Mobile Phase B: 0.05% FA in ACN; Flow Rate: 0.5 mL/min; Column Oven Temp. 50 °C). Chiral HPLC: 93.7% purity; R_T_ 7.48 min (CHIRALPAK IG 250 × 4.6 mm 5 µm; Mobile Phase A: 0.1% Isopropylamine in n-Hexane, Mobile Phase B: ACN; A/B: 70:30; Flow rate: 1.0 mL/min). HRMS (ESI⁺): Calculated for C₁₉H₂₄O₄N₄F₃S 461.1465; found 461.1456

### Synthesis of (*R*) and (*S*) *N*-(4-((2-(hydroxymethyl)piperidin-1-yl)sulfonyl)phenyl)-1-methyl-3-(trifluoromethyl)-1*H*-pyrazole-5-carboxamide (27 and 28)

#### Step 1: Synthesis of benzyl 2-(hydroxymethyl)piperidine-1-carboxylate

##### 101

To a stirred solution of 2-piperidylmethanol (1 g, 8.68 mmol, 1 eq) in Acetone (10 mL) and water (10 mL) was added Sodium carbonate (12 g, 113 mmol, 13 eq) and benzyl chloro formate (9 g, 52.76 mmol) at 0 °C. The reaction mixture was stirred at room temperature for 16 h. The reaction mixture was concentrated, diluted with EtOAc (20 mL) and washed with water (20 mL). The combined organic layers were dried over anhydrous sodium sulfate, filtered, and concentrated under vacuum to afford **101** (1.5 g, 69 %) as a brown solid. LCMS: *m/z* 250.2 [M+H]^+^.

#### Step 2: Synthesis of benzyl 2-(((tert-butyldimethylsilyl)oxy)methyl)piperidine-1-carboxylate

##### 102

To a stirred solution of **101** (1.5 g, 6.0 mmol) in DMF (20 mL) was added Imidazole (1.7 g, 25 mmol, 4.1 eq) and tert-butyldimethylchlorosilane (2 g, 13.1 mmol, 2.1 eq) at 0 °C. The reaction mixture was stirred at room temperature for 16 h. The reaction mixture was extracted with heptane (60 mL) dried over anhydrous sodium sulfate, filtered, and concentrated to afford **102** (1.8 g, 82 %) as colourless liquid. LCMS: *m/z* 364.1 [M+H]^+^.

#### Step 3: Synthesis of 2-(((tert-butyldimethylsilyl)oxy)methyl)piperidine

##### 103

To a stirred solution of **102** (1 g, 2.75 mmol, 1 eq) in Ethanol (20 mL) was added 10% Palladium (400 mg, 3.74 mmol, 1.3 eq) at RT. The reaction mixture was stirred at room temperature under H_2_ (40 Psi) for 16 h. The progress of the reaction was monitored by TLC. The reaction mixture was filtered through celite, filtrate was concentrated to afford **103** (400 mg, 56 %) as a liquid. LCMS: *m/z* 231.6 [M+H]^+^.

#### Step 4: Synthesis of 2-(((tert-butyldimethylsilyl)oxy)methyl)-1-((4-nitrophenyl)sulfonyl) piperidine

##### 104

To a stirred solution of **103** (400 mg, 1.74 mmol, 1 eq) in DCM (10 mL) was added N,N-Diisopropylethylamine (5 mL) and 4-nitrobenzenesulfonyl chloride (550 mg, 2.23 mmol, 1.2 eq) at RT. The reaction mixture was stirred at room temperature for 3 h. The progress of the reaction was monitored by TLC. The reaction mixture was concentrated, diluted with EtOAc (20 mL) and washed with water (20 mL). The combined organic layers were dried over anhydrous sodium sulfate, filtered, and concentrated under vacuum to obtain crude. The crude was purified by Prep HPLC to afford **104** (710 mg, 98 %) as a white solid. ^1^H NMR (400 MHz, DMSO-d_6_) δ = 8.39 (d, *J* = 8.8 Hz, 2H), 8.11 (d, *J* = 9.0 Hz, 2H), 3.96 (q, *J* = 6.4 Hz, 1H), 3.77 - 3.66 (m, 2H), 3.60 (dd, *J* = 6.2, 10.2 Hz, 1H), 3.15 - 3.05 (m, 1H), 1.70 (d, *J* = 13.6 Hz, 1H), 1.49 - 1.39 (m, 2H), 1.29 - 1.17 (m, 2H), 1.02 (td, *J* = 4.6, 13.1 Hz, 1H), 0.84 (s, 9H), 0.02 (s, 6H) ppm. LCMS: *m/z* 415.0 [M+H]^+^.

#### Step 5: Synthesis of 4-((2-(((tert-butyldimethylsilyl)oxy)methyl)piperidin-1-yl)sulfonyl)aniline

##### 105

To a stirred solution of **104** (700 mg, 1.6 mmol, 1 eq) in Ethanol (10 mL) was added 10% Palladium (350 mg, 3.27 mmol, 1.9 eq) at RT. The reaction mixture was stirred under H_2_ (40 psi) at room temperature for 16 h. The reaction mixture was filtered through celite and concentrated to afford **105** (250 mg, 35 %) as a white solid. LCMS: *m/z* 384.9 [M+H]^+^.

#### Step 6: Synthesis of N-(4-((2-(((tert-butyldimethylsilyl)oxy)methyl)piperidin-1-yl)sulfonyl)phenyl)-1-methyl-3-(trifluoromethyl)-1H-pyrazole-5-carboxamide

##### 106

To a stirred solution of **105** (50 mg, 0.13 mmol, 1 eq) in dichloromethane (2 mL) was added N,N-Diisopropylethylamine (34 mg, 0.26 mmol, 2 eq) and **110** (50 mg, 0.23 mmol, 1.7 eq) at 0 °C. The reaction mixture was stirred at room temperature for 16 h. The progress of the reaction was monitored by TLC. The reaction mixture was concentrated, diluted with EtOAc (20 mL) and washed with water (20 mL). The combined organic layers were dried over anhydrous sodium sulfate, filtered, concentrated under vacuum to obtain crude. The crude was purified with combi-flash to afford **106** (30 mg, 41%) as a white solid. LCMS: *m/z* 561.4 [M+H]^+^.

#### Step 7: Synthesis of racemic and (R) and (S) N-(4-((2-(hydroxymethyl)piperidin-1-yl)sulfonyl)phenyl)-1-methyl-3-(trifluoromethyl)-1H-pyrazole-5-carboxamide (27 and 28)

##### 107

To a stirred solution of **106** (40 mg, 0.07 mmol) in Ethanol (3 mL) was added TBAF (1.0 mol/L) in THF (2 mL, 2.0 mmol) at 0 °C. The reaction mixture was stirred at room temperature for 16 h. The progress of the reaction was monitored by TLC. The reaction mixture was concentrated under vacuum to obtain the crude. The crude was washed with pentane (10 mL) to afford the racemic intermediate **107** (30 mg, 83%) which was separated by SFC to afford **27** (15 mg) as light pink solid and **28** (12 mg) as a light brown solid. The absolute stereochemical configurations are unknown.

**27:** ¹H NMR (400 MHz, DMSO-d₆) δ = 10.71 (s, 1H), 7.95 (d, *J* = 8.8 Hz, 2H), 7.83 (d, *J* = 8.8 Hz, 2H), 7.54 (s, 1H), 4.42 (t, *J* = 5.1 Hz, 1H), 4.18 (s, 3H), 3.86-3.80 (m, 1H), 3.65–3.51 (m, 1H), 3.38–3.37 (m, 1H), 3.33-3.30 (m, 1H), 3.00–2.94 (m, 1H), 1.74–1.70 (m, 1H), 1.45–1.41 (m, 3H), 1.23–1.03 (m, 2H) ppm. ¹³C NMR: (100 MHz, DMSO-d_6_) δ = 157.2, 141.7, 138.5 (q), 136.9, 136.3, 127.7, 122.4, 120.0 (q), 106.9, 58.6, 53.5, 41.2, 29.0, 23.9, 23.4, 17.8 ppm. LCMS: 98.3% purity; *m/z* 447.0 [M+H]⁺, R_T_ 1.83 min (X-Select C18 3 × 50 mm 2.5 µm; Mobile Phase: A: 2.5 mM ammonium bicarbonate, 5% ACN in Water, B: ACN; Flow rate: 1.0 mL/min; Column Temperature: 40 °C). HPLC: 98.3% purity; R_T_ 8.36 min (X-Bridge C18 5 µm 150 mm × 4.6 mm; Mobile Phase A: 5 mM ammonium bicarbonate in Water, Mobile Phase B: ACN; Flow Rate: 1.0 mL/min). Chiral HPLC: 98.5% purity; R_T_ 8.78 min (CHIRALPAK IG 250 × 4.6 mm 5 µm; Mobile Phase A: 0.1% formic acid in n-Hexane, Mobile Phase B: 1:1 DCM:IPA; A/B: 60:40; Flow rate: 1.0 mL/min). HRMS (ESI⁺): Calculated for C_18_H_22_F_3_N_4_O_4_S 447.1308; found 447.1300.

**28:** ¹H NMR (400 MHz, DMSO-d₆) δ = 10.72 (s, 1H), 7.94 (d, *J* = 8.80 Hz, 2H), 7.84 (d, *J* = 8.80 Hz, 2H), 7.55 (s, 1H), 4.77 (t, *J* = 6.00 Hz, 1H), 4.18 (s, 3H), 3.86 (q, *J* = 5.20 Hz, 1H), 3.64 (d, *J* = 12.00 Hz, 1H), 3.58-3.51 (m, 1H), 3.37 (q, *J* = 5.60 Hz, 1H), 3.01-2.94 (m, 1H), 1.72 (d, *J* = 13.20 Hz, 1H), 1.48-1.35 (m, 3H), 1.21-1.16 (m, 2H) ppm. ¹³C NMR: (100 MHz, DMSO-d_6_) δ = 157.2, 141.8, 138.7 (q), 136.9, 136.3, 127.7, 122.4, 120.1, 106.9, 58.6, 53.5, 41.2, 29.0, 23.9, 23.4, 17.8 ppm. LCMS: 95.1% purity; *m/z* 445.2 [M-H]^-^. R_T_ 1.79 min (CORTECS C18 30 × 3.0 mm 1.6 µm; Mobile Phase A: 0.05% FA in water, Mobile Phase B: 0.05% FA in ACN; Flow rate: 0.85 mL/min; Column Temperature: 45 °C). HPLC: 95.0% purity; R_T_ 5.98 min (YMC Triart C18 2.1 × 100 mm 1.9 µm; Mobile Phase A: 0.05% FA in water, Mobile Phase B: 0.05% FA in ACN; Flow Rate: 0.5 mL/min; Column Temperature: 50 °C). Chiral HPLC: 100% purity; R_T_ 7.64 min (CHIRALPAK IC 250 × 4.6 mm 5 µm; Mobile Phase A: 0.1% FA in n-Hexane, Mobile Phase B: DCM:IPA (1:1); A/B: 60:40; Flow rate: 1.0 mL/min). HRMS (ESI⁺): Calculated for C_18_H_22_F_3_N_4_O_4_S 447.1308; found 447.1302.

### Synthesis of 1-methyl-*N*-(4-(piperidin-1-ylsulfonyl) phenyl)-3-(trifluoromethyl)-1*H*-pyrazole-5-carboxamide (29)

#### Step 1: Synthesis of 1-((4-nitrophenyl)sulfonyl)piperidine

##### 108

To a stirred solution of piperidine (500 mg, 5.87 mmol, 1 eq) in DCM (10 mL) was added N, N-Diisopropylethylamine (4 mL, 21.7 mmol) and 4-nitrobenzenesulfonyl chloride (520 mg, 2.35 mmol, 0.4 eq) at 0 °C. The reaction mixture was stirred at room temperature for 16 h. The reaction mixture was concentrated, diluted with EtOAc (20 mL) and washed with water (20 mL). The combined organic layers were dried over anhydrous sodium sulphate, filtered, concentrated and purified by combi flash column chromatography eluted with 30% of EtOAc in heptane to afford **108** (410 mg, 25 %) as a yellow solid. ^1^H NMR (400 MHz, DMSO-d_6_) δ = 8.44 (d, *J* = 8.8 Hz, 2H), 8.00 (d, *J* = 8.8 Hz, 2H), 2.98 - 2.94 (m, 4H), 1.54 (q, *J* = 5.6 Hz, 4H), 1.40 - 1.35 (m, 2H) ppm. LCMS: *m/z* 270.8 [M+H]^+^.

#### Step 2: Synthesis of 4-(piperidin-1-ylsulfonyl) aniline

##### 109

To a stirred solution of **108** (300 mg, 1.11 mmol, 1 eq) in Ethanol (3 mL) was added 10% Palladium (150 mg). The reaction mixture was stirred at room temperature for 16 h under H_2_ (50 psi). The reaction mixture was concentrated under vacuum to afford **109** (210 mg, 78 %) as a colourless semisolid. The crude was used directly in the next step without purification. LCMS: *m/z* 241.1 [M+H]^+^.

#### Step 3: Synthesis of 1-methyl-3-(trifluoromethyl)-1H-pyrazole-5-carbonyl chloride

##### 110

To stirred solution of **82** (100 mg, 0.51 mmol, 1 eq) in DCM (1 mL) and DMF (0.3 mL) was added oxalyl chloride (78 mg, 0.61 mmol, 1.2 eq) at 0 °C under degassed N_2_. The reaction mixture was stirred at room temperature for 2 h. The reaction mixture was concentrated under vacuum to afford **110** (80 mg, 73%) as a colourless oil was used directly in the next step without purification.

#### Step 3: Synthesis of 1-methyl-N-(4-(piperidin-1-ylsulfonyl) phenyl)-3-(trifluoromethyl)-1H-pyrazole-5-carboxamide (29)

To a stirred solution of **109** (100 mg, 0.41 mmol, 1 eq) in DCM (1 mL) was added N, N-Diisopropylethylamine (0.15 mL, 0.83 mmol, 2 eq) and **110** (115 mg, 0.54 mmol, 1.3 eq) at 0 °C. The reaction mixture was stirred at room temperature for 4 h. The reaction mixture was concentrated under vacuum to obtain crude. The crude was purified by combi flash column chromatography eluted with 45-60% EtOAc in Heptane to afford **29** (30 mg, 17 %) as a white solid. ¹H NMR (400 MHz, DMSO-d₆) δ = 10.74–10.64 (m, 1H), 7.99 (d, *J* = 8.8 Hz, 2H), 7.75 (d, *J* = 8.8 Hz, 2H), 7.55 (s, 1H), 4.18 (s, 3H), 2.91–2.84 (m, 4H), 1.59–1.48 (m, 4H), 1.36 (d, *J* = 3.8 Hz, 2H) ppm. ¹³C NMR (400 MHz, DMSO-d₆) δ = 157.2, 142.3, 138.6, 136.9, 130.3, 128.6, 121.1, 120.1, 106.9, 46.6, 40.0, 24.6, 22.8 ppm. LCMS: 99.6% purity; *m/z* 416.9 [M+H]⁺, R_T_ 2.32 min (X-Select CSH C18 50 × 3.0 mm 2.5 µm; Mobile Phase A: 0.05% Formic Acid in Water, Mobile Phase B: 0.05% Formic Acid in Acetonitrile; Flow rate: 1.0 mL/min; Column Temperature: 40 °C). HPLC: 98.9% purity; R_T_ 9.21 min (X-Bridge C18 4.6 × 150 mm 5 µm; Mobile Phase A: 5 mM Ammonium Bicarbonate in Water, Mobile Phase B: Acetonitrile; Injection Volume: 5.0 µL; Flow Rate: 1.0 mL/min). HRMS (ESI⁺): Calculated for C₁₇H₂₀F₃N₄O₃S 417.1203; found 417.1197 [M+H]^+^.

### Synthesis of (*R*) and (*S*) *N*-(4-((3-(2-hydroxyethyl)pyrrolidin-1-yl)sulfonyl)phenyl)-1-methyl-3-(trifluoromethyl)-1*H*-pyrazole-5-carboxamide (30 and 31)

#### Step 1: Synthesis of 1-methyl-N-phenyl-3-(trifluoromethyl)-1H-pyrazole-5-carboxamide

##### 111

To a stirred solution of **82** (500 mg, 2.57 mmol) in DMF (5 mL) was added HATU (1.51 g, 3.86 mmol) and DIPEA (1.35 mL, 7.73 mmol) at 0 °C followed by an addition of aniline (0.28 mL, 3.09 mmol). The resulting reaction mixture was allowed to stir at RT for 16 h. The reaction mixture was quenched with ice water, solid was precipitated. The precipitate was filtered and dried under vacuum to obtain **111** (600 mg, 86%) crude as brown solid. The crude product was directly used in the next step without any further purification. ^1^H NMR (400 MHz, DMSO-d_6_) δ = 10.39 (br s, 1H), 7.72 (d, *J* = 8.0 Hz, 2H), 7.51 (s, 1H), 7.38 (t, *J* = 8.0 Hz, 2H), 7.15 (t, *J* = 7.6 Hz, 1H), 4.17 (s, 3H) ppm. LCMS: *m/z* 270.1 [M+H]^+^.

#### Step 2: Synthesis of 4-(1-methyl-3-(trifluoromethyl)-1H-pyrazole-5-carboxamido)benzenesulfonyl chloride

##### 112

To a stirred solution of **111** (200 mg, 0.74 mmol) was added chlorosulfonic acid (2 mL) at 0 °C under nitrogen atmosphere. The resulting reaction mixture was allowed to stir at RT for 2 h. The reaction mixture was quenched with ice water (10 mL) and extracted with DCM (2 x 10 mL). Combined organic layer was dried over anhydrous Na_2_SO_4,_ filtered and the filtrate was concentrated under reduced pressure to obtain **112** (200 mg, 73%) as brown gummy solid. LCMS: *m/z* 368.1 [M+H]^+^.

#### Step 3: Synthesis of (R) and (S) N-(4-((3-(2-hydroxyethyl)pyrrolidin-1-yl)sulfonyl)phenyl)-1-methyl-3-(trifluoromethyl)-1H-pyrazole-5-carboxamide (30 and 31)

To a stirred solution of **112** (200 mg, 0.54 mmol) in DCM (5 mL) were added 2-(pyrrolidin-2-yl)ethan-1-ol (70 mg, 0.65 mmol) and Et_3_N (0.11 mL, 0.81 mmol) at 0 °C under N_2_ atmosphere and the reaction was stirred at room temperature for 16 h. The reaction mixture was quenched with cool water (10 mL) and extracted with EtOAc (2 x 10 mL). The combined organic layers were dried over Na_2_SO_4_, filtered, and concentrated under reduced pressure. The crude was further purified by flash chromatography eluted with 80% EtOAc in n-Hexane to afford the racemate (220 mg, 90.6%) which was further purified by chiral SFC to afford **30** (95 mg) and **31** (95 mg) as white solids. The absolute stereochemical configurations are unknown.

**30:** ¹H NMR (400 MHz, DMSO-d₆) δ = 10.73 (s, 1H), 8.02–7.95 (m, 2H), 7.86–7.79 (m, 2H), 7.55 (s, 1H), 4.42–4.36 (m, 1H), 4.18 (s, 3H), 3.39–3.35 (m, 2H), 3.27–3.22 (m, 2H), 3.12–3.07 (m, 1H), 2.72 (dd, *J* = 8.5, 9.9 Hz, 1H), 2.05–1.96 (m, 1H), 1.92–1.83 (m, 1H), 1.36–1.27 (m, 3H) ppm. LCMS: 98.6% purity; *m/z* 447.0 [M+H]⁺, R_T_ 3.92 min. HPLC: 99.4% purity; R_T_ 4.82 min (BAKERBOND 1.8 µm C18 100 mm × 2.1 mm; Mobile Phase A: 0.05% TFA in Water, Mobile Phase B: 0.05% TFA in Acetonitrile; Column Temperature: 50 °C; Flow Rate: 0.5 mL/min; Gradient: 0/5, 1/5, 6/90, 8.5/90, 8.8/5, 11/5; Diluent: ACN:Water). Chiral HPLC: 95.6% purity; R_T_ 8.37 min (BAKERBOND 1.8 µm C18 100 mm × 2.1 mm; Mobile Phase A: 0.05% TFA in Water, Mobile Phase B: 0.05% TFA in Acetonitrile; Column Temperature: 50 °C; Flow Rate: 0.5 mL/min; Gradient: 0/5, 1/5, 6/90, 8.5/90, 8.8/5, 11/5; Diluent: ACN:Water). HRMS (ESI⁺): Calculated for C₁₈H₂₂F₃N₄O₄S 447.1308; found 447.1302 [M+H]⁺.

**31:** ¹H NMR (400 MHz, DMSO-d₆) δ = 10.73 (s, 1H), 8.02–7.95 (m, 2H), 7.86–7.79 (m, 2H), 7.55 (s, 1H), 4.42–4.36 (m, 1H), 4.18 (s, 3H), 3.39–3.35 (m, 2H), 3.27–3.22 (m, 2H), 3.12–3.07 (m, 1H), 2.72 (dd, *J* = 8.5, 9.9 Hz, 1H), 2.05–1.96 (m, 1H), 1.92–1.83 (m, 1H), 1.36–1.27 (m, 3H) ppm. LCMS: 95.7% purity; *m/z* 447.0 [M+H]⁺, R_T_ 3.92 min. HPLC: 95.1% purity; R_T_ 4.80 min (BAKERBOND 1.8 µm C18 100 mm × 2.1 mm; Mobile Phase A: 0.05% TFA in Water, Mobile Phase B: 0.05% TFA in Acetonitrile; Column Temperature: 50 °C; Flow Rate: 0.5 mL/min; Gradient: 0/5, 1/5, 6/90, 8.5/90, 8.8/5, 11/5; Diluent: ACN:Water). Chiral HPLC: 97.8% purity; R_T_ 7.10 min (BAKERBOND 1.8 µm C18 100 mm × 2.1 mm; Mobile Phase A: 0.05% TFA in Water, Mobile Phase B: 0.05% TFA in Acetonitrile; Column Temperature: 50 °C; Flow Rate: 0.5 mL/min; Gradient: 0/5, 1/5, 6/90, 8.5/90, 8.8/5, 11/5; Diluent: ACN:Water).

### Synthesis of (*R*) and (*S*) *N*-(4-((2-(2-hydroxyethyl)pyrrolidin-1-yl)sulfonyl)phenyl)-1-methyl-3-(trifluoromethyl)-1*H*-pyrazole-5-carboxamide (32 and 33)

To a stirred solution of **112** (200 mg, 0.54 mmol) in DCM (5 mL) were added 2-(pyrrolidin-2-yl)ethan-1-ol (70 mg, 0.65 mmol) and Et_3_N (0.11 mL, 0.81 mmol) at 0 °C under N_2_ atmosphere and the reaction was stirred at room temperature for 16 h. The reaction mixture was quenched with cool water (10 mL) and extracted with EtOAc (2 x 10 mL). The combined organic layers were dried over Na_2_SO_4_, filtered, and concentrated under reduced pressure. The crude was further purified by flash chromatography eluted with 80% EtOAc in n-Hexane to afford the racemate (220 mg, 90.6%) which was further purified by chiral SFC to afford **32** (95 mg) and **33** (95 mg) as white solids. The absolute stereochemical configurations are unknown.

**32:** ^1^H NMR (400 MHz, DMSO-d_6_): δ 10.73 (s, 1H), 8.01 - 7.95 (m, 2H), 7.87 - 7.80 (m, 2H), 7.54 (s, 1H), 4.43 (t, *J* = 5.2 Hz, 1H), 4.18 (s, 3H), 3.70 - 3.61 (m, 1H), 3.51 - 3.42 (m, 2H), 3.29 - 3.25 (m, 1H), 3.19 - 3.10 (m, 1H), 1.98 - 1.88 (m, 1H), 1.75 - 1.66 (m, 1H), 1.61 - 1.33 (m, 4H). ^13^C NMR (100 MHz, DMSO-d_6_): 157.2, 142.2, 138.5 (q), 136.9, 132.0, 128.4, 121.1 (q), 120.1, 106.9, 58.1, 57.9, 48.6, 40.0, 30.3, 23.5 ppm. LCMS: 99.9%, *m/z* 447.3 [M+H]^+^, R_T_: 2.09 min (Column: BAKERBOND 1.8 µm C18, 50 mm X 2.1 mm Mobile Phase A: 0.05% TFA in Water Mobile Phase B: 0.05% TFA in Acetonitrile; Colum Temperature: 40°C, Flow rate: 0.6 mL/min. HPLC: 99.9%, R_T_: 4.91 min. (Column: BAKERBOND 1.8 µm C18,100 mm x 2.1 mm Mobile Phase A: 0.05% TFA in Water Mobile Phase B: 0.05% TFA in Acetonitrile, Colum Temperature: 50°C, Flow rate: 0.5 mL/ min). Chiral HPLC: 99.8%, R_T_: 11.05 min. (Flow rate: 1 ml/min, Column: CHIRALPAK IC (250X4.6mm,5μm), Mobile phase-A: n-Hexane, Mobile phase-B: IPA: DCM(1:1), A:B: 65:35, Injection Volume: 21.00 µl). HRMS (ESI^+^): Calculated for C_18_H_22_F_3_N_4_O_4_S, 447.1308; found, 447.1301 [M+H]^+^.

**33:** ^1^H NMR (400 MHz, DMSO-d_6_): δ 10.73 (s, 1H), 8.01 - 7.95 (m, 2H), 7.87 - 7.80 (m, 2H), 7.54 (s, 1H), 4.43 (t, *J* = 5.2 Hz, 1H), 4.18 (s, 3H), 3.70 - 3.61 (m, 1H), 3.51 - 3.42 (m, 2H), 3.29 - 3.25 (m, 1H), 3.19 - 3.10 (m, 1H), 1.98 - 1.88 (m, 1H), 1.75 - 1.66 (m, 1H), 1.61 - 1.33 (m, 4H). LCMS: 99.8%, *m/z* 447.3 [M+H]^+^, R_T_: 2.09 min. HPLC: 99.6%, R_T_: 4.91 min. (Column: BAKERBOND 1.8um C18,100 mm X 2.1 mm Mobile Phase A: 0.05% TFA in Water Mobile Phase B: 0.05% TFA in Acetonitrile), Colum Temperature: 50°C, Flow rate: 0.5 mL/ min, Gradient: 0/5, 1/5, 6/90, 8.5/90, 8.8/5, 11/5, Diluent: ACN:Water. Chiral HPLC: 100%, R_T_: 8.58 min. (Flow rate: 1 ml/min, Column: CHIRALPAK IC (250X4.6mm,5μm), Mobile phase-A: n-Hexane, Mobile phase-B: IPA: DCM(1:1), A:B: 65:35, Injection Volume: 21.00 µl). HRMS (ESI^+^): Calculated for C_18_H_22_F_3_N_4_O_4_S, 447.1308; found, 447.1301 [M+H]^+^.

### Synthesis of (*R*) and (*S*) *N*-(4-((3-(2-hydroxyethyl)piperidin-1-yl)sulfonyl)phenyl)-1-methyl-3-(trifluoromethyl)-1*H*-pyrazole-5-carboxamide (34 and 35)

To a stirred solution of **112** (200 mg, 0.54 mmol) in DCM (5 mL) were added 2-(piperidin-3-yl)ethan-1-ol (80 mg, 0.65 mmol) and Et_3_N (0.11 mL, 0.81 mmol) at 0 °C under N_2_ atmosphere and the reaction was stirred at room temperature for 16 h. The reaction mixture was quenched with cool water (10 mL) and extracted with EtOAc (2 x 10 mL). The combined organic layers were dried over Na_2_SO_4_, filtered, and concentrated under reduced pressure. The crude was further purified by flash chromatography eluted with 80% EtOAc in n-Hexane to the racemate (120 mg, 47.91%) which was further purified by chiral SFC to afford **34** (30 mg) and **35** (35 mg) as white solids. The absolute stereochemical configurations are unknown.

**34:** ¹H NMR (400 MHz, DMSO-d₆) δ = 10.75 (s, 1H), 8.02–7.95 (m, 2H), 7.80–7.73 (m, 2H), 7.51 (s, 1H), 4.42 (t, *J* = 5.0 Hz, 1H), 4.18 (s, 3H), 3.53–3.39 (m, 4H), 2.30–2.21 (m, 1H), 1.98 (t, *J* = 10.6 Hz, 1H), 1.72–1.60 (m, 3H), 1.51–1.40 (m, 1H), 1.38–1.22 (m, 2H), 0.93–0.80 (m, 1H) ppm. ¹³C NMR (100 MHz, DMSO-d₆) δ = 157.4, 142.8, 138.5 (q), 137.3, 130.1, 128.5, 121.1 (q), 120.2, 106.8, 58.1, 51.4, 46.4, 40.0, 36.1, 32.0, 29.4, 24.0 ppm. LCMS: 99.5% purity; *m/z* 461.3 [M+H]⁺, R_T_ 2.14 min. HPLC: 96.6% purity; R_T_ 5.14 min (BAKERBOND 1.8 µm C18 100 mm × 2.1 mm; Mobile Phase A: 0.05% TFA in Water, Mobile Phase B: 0.05% TFA in Acetonitrile). Chiral HPLC: 100.0% purity; R_T_ 10.78 min (CHIRALPAK IG 250 × 4.6 mm 5 µm; Mobile Phase A: MeOH (100%); Flow rate: 1.0 mL/min; Injection Volume: 10 µL). HRMS (ESI⁺): Calculated for C₁₉H₂₄F₃N₄O₄S 461.1465; found 461.1456 [M+H]⁺.

**35:** ¹H NMR (400 MHz, DMSO-d₆) δ = 10.75 (s, 1H), 8.02–7.95 (m, 2H), 7.80–7.73 (m, 2H), 7.55 (s, 1H), 4.42 (t, *J* = 5.0 Hz, 1H), 4.18 (s, 3H), 3.53–3.39 (m, 4H), 2.30–2.21 (m, 1H), 1.98 (t, *J* = 10.6 Hz, 1H), 1.72–1.60 (m, 3H), 1.51–1.40 (m, 1H), 1.38–1.22 (m, 2H), 0.93–0.80 (m, 1H) ppm. ¹³C NMR (100 MHz, DMSO-d₆) δ = 157.4, 142.8, 138.5 (q), 137.3, 130.1, 128.5, 121.1 (q), 120.2, 106.8, 58.1, 51.4, 46.4, 40.0, 36.1, 32.0, 29.4, 24.0 ppm. LCMS: 99.2% purity; *m/z* 461.3 [M+H]⁺, R_T_ 2.14 min. HPLC: 99.1% purity; R_T_ 5.14 min (BAKERBOND 1.8 µm C18 100 mm × 2.1 mm; Mobile Phase A: 0.05% TFA in Water, Mobile Phase B: 0.05% TFA in Acetonitrile). Chiral HPLC: 100.0% purity; R_T_ 4.62 min (CHIRALPAK IG 250 × 4.6 mm 5 µm; Mobile Phase A: MeOH (100%); Flow rate: 1.0 mL/min; Injection Volume: 10 µL). HRMS (ESI⁺): Calculated for C₁₉H₂₄F₃N₄O₄S 461.1465; found 461.1460 [M+H]⁺.

Synthesis of (*S*)-*N*-(4-((3-hydroxypyrrolidin-1-yl)sulfonyl)phenyl)-1-methyl-3-(trifluoromethyl)-1*H*-pyrazole-5-carboxamide (36) Following the procedure described for **39** with (*S*)-pyrrolidin-3-ol to afford **36** (130 mg, 76.2%) as a white solid. ¹H NMR (400 MHz, DMSO-d₆) δ = 10.73 (s, 1H), 8.01–7.93 (m, 2H), 7.81 (d, *J* = 8.9 Hz, 2H), 7.55 (s, 1H), 4.88 (d, *J* = 3.5 Hz, 1H), 4.18 (s, 3H), 4.15 (d, *J* = 2.6 Hz, 1H), 3.28–3.15 (m, 3H), 3.00 (dd, *J* = 1.3, 10.6 Hz, 1H), 1.80–1.68 (m, 1H), 1.66–1.58 (m, 1H) ppm. LCMS: 99.7% purity; *m/z* 417.2 [M–H]⁻, R_T_ 1.72 min. HPLC: 99.4% purity; R_T_ 4.70 min (BAKERBOND 1.8 µm C18 100 mm × 2.1 mm; Mobile Phase A: 0.05% TFA in Water, Mobile Phase B: 0.05% TFA in Acetonitrile; Gradient: 0/5, 1/5, 6/90, 8.5/90, 8.8/5, 11/5; Flow Rate: 0.5 mL/min; Column Temperature: 50 °C). Chiral HPLC: 99.8% purity; R_T_ 5.73 min (CHIRALPAK IH 250 × 4.6 mm 5 µm; Mobile Phase A: n-Hexane, Mobile Phase B: EtOH:MeOH (1:1); A/B: 70:30; Flow Rate: 1.0 mL/min; Injection Volume: 7 µL).

### Synthesis of (*S*)-*N*-(4-((3-(hydroxymethyl)pyrrolidin-1-yl)sulfonyl)phenyl)-1-methyl-3-(trifluoromethyl)-1*H*-pyrazole-5-carboxamide (37)

Following the procedure described for **39** with (*S*)-pyrrolidin-3-ylmethanol to afford **37** (85 mg, 48.2%). ¹H NMR (400 MHz, DMSO-d₆) δ = 10.74 (s, 1H), 8.02–7.95 (m, 2H), 7.85–7.79 (m, 2H), 7.55 (s, 1H), 4.65–4.58 (m, 1H), 4.18 (s, 3H), 3.26–3.09 (m, 5H), 2.90 (dd, *J* = 6.6, 10.1 Hz, 1H), 2.16–2.09 (m, 1H), 1.82–1.71 (m, 1H), 1.50–1.40 (m, 1H) ppm. LCMS: 99.1% purity; *m/z* 433.2 [M+H]⁺, R_T_ 1.79 min. HPLC: 99.5% purity; R_T_ 4.79 min (BAKERBOND 1.8 µm C18 100 mm × 2.1 mm; Mobile Phase A: 0.05% TFA in Water, Mobile Phase B: 0.05% TFA in Acetonitrile). Chiral HPLC: 99.4% purity; R_T_ 5.45 min (CHIRALPAK IH 250 × 4.6 mm 5 µm; Mobile Phase A: n-Hexane, Mobile Phase B: EtOH:MeOH (1:1); A/B: 70:30; Flow Rate: 1.0 mL/min; Injection Volume: 7 µL).

### Synthesis of (*R*)-*N*-(4-((3-hydroxypyrrolidin-1-yl)sulfonyl)phenyl)-1-methyl-3-(trifluoromethyl)-1*H*-pyrazole-5-carboxamide (38)

Following the procedure described for **39** with (*R*)-pyrrolidin-3-ol to afford **38** (85 mg, 49.8%) as a white solid. ¹H NMR (400 MHz, DMSO-d₆) δ = 10.73 (s, 1H), 8.01–7.93 (m, 2H), 7.81 (d, *J* = 8.9 Hz, 2H), 7.55 (s, 1H), 4.88 (d, *J* = 3.5 Hz, 1H), 4.18 (s, 3H), 4.15 (d, *J* = 2.6 Hz, 1H), 3.28–3.15 (m, 3H), 3.00 (dd, *J* = 1.3, 10.6 Hz, 1H), 1.80–1.68 (m, 1H), 1.66–1.58 (m, 1H) ppm. LCMS: 99.4% purity; *m/z* 419.2 [M+H]⁺, R_T_ 1.78 min. HPLC: 99.9% purity; R_T_ 4.71 min (BAKERBOND 1.8 µm C18 100 mm × 2.1 mm; Mobile Phase A: 0.05% TFA in Water, Mobile Phase B: 0.05% TFA in Acetonitrile; Gradient: 0/5, 1/5, 6/90, 8.5/90, 8.8/5, 11/5). Chiral HPLC: 99.6% purity; R_T_ 5.62 min (CHIRALPAK IH 250 × 4.6 mm 5 µm; Mobile Phase A: n-Hexane, Mobile Phase B: EtOH:MeOH (1:1); A/B: 70:30; Flow rate: 1.0 mL/min; Injection Volume: 7 µL).

### Synthesis of (*R*)-*N*-(4-((3-(hydroxymethyl)pyrrolidin-1-yl)sulfonyl)phenyl)-1-methyl-3-(trifluoromethyl)-1*H*-pyrazole-5-carboxamide (39)

To a stirred solution of **112** (200 mg, 0.54 mmol) in DCM (5 mL) was added (*R*)-pyrrolidin-3-ylmethanol (70 mg, 0.65 mmol) and Et_3_N (0.16 mL, 1.08 mmol) at 0 °C under N_2_ atmosphere and the reaction was stirred at room temperature for 16 h. The reaction mixture was quenched with cool water (10 mL) and extracted with EtOAc (2 x 10 mL). The combined organic layers were dried over Na_2_SO_4_, filtered, and concentrated under reduced pressure. The crude was further purified by flash chromatography eluted with 80% EtOAc in n-Hexane to afford **39** (65 mg, 27.64%) as white solid. ¹H NMR (400 MHz, DMSO-d₆) δ = 10.74 (s, 1H), 8.02–7.95 (m, 2H), 7.85–7.79 (m, 2H), 7.55 (s, 1H), 4.65–4.58 (m, 1H), 4.18 (s, 3H), 3.26–3.09 (m, 5H), 2.90 (dd, *J* = 6.6, 10.1 Hz, 1H), 2.16–2.09 (m, 1H), 1.82–1.71 (m, 1H), 1.50–1.40 (m, 1H) ppm. LCMS: 98.5% purity; *m/z* 433.1 [M+H]⁺, R_T_ 4.66 min. HPLC: 99.4% purity; R_T_ 4.74 min (BAKERBOND 1.8 µm C18 100 mm × 2.1 mm; Mobile Phase A: 0.05% TFA in Water, Mobile Phase B: 0.05% TFA in Acetonitrile).

### Synthesis of 1-methyl-*N*-(4-(pyrrolidin-1-ylsulfonyl)phenyl)-3-(trifluoromethyl)-1*H*-pyrazole-5-carboxamide (40)

To a stirred solution of 4-pyrrolidin-1-ylsulfonylaniline (100 mg, 0.442 mmol, 1 eq) in CH_2_Cl_2_ (1 mL) was added pyridine (0.1 mL) and the reaction mixture was stirred at RT for 15 minutes. **110** (93 mg, 0.442 mmol, 1 eq) in (1 ml) was then added. The resulting reaction mixture was allowed to stir at RT for 5 h. The reaction mixture was quenched with water (10 mL) and extracted with CH_2_Cl_2_ (3 X 10 mL). The combined organic layer was dried over Na_2_SO_4_ and concentrated *in vacuo* to obtain crude. The crude was purified by combi-flash column chromatography eluting with 40-50% ethyl acetate in n-Heptane gradient to afford **40** (26 mg, 11%) as an off white solid. ¹H NMR (400 MHz, DMSO-d₆) δ = 10.73 (s, 1H), 7.98 (d, *J* = 8.9 Hz, 2H), 7.83 (d, *J* = 8.9 Hz, 2H), 7.55 (s, 1H), 4.18 (s, 3H), 3.14 (br t, *J* = 6.7 Hz, 4H), 1.68–1.61 (m, 4H) ppm. ¹³C NMR (100 MHz, DMSO-d₆) δ = 157.2, 142.2, 138.5 (q), 136.9, 131.0, 128.5, 121.1 (q), 120.1, 112.7, 106.9, 47.8, 24.7 ppm. LCMS: 98.2% purity; *m/z* 403.3 [M+H]⁺, R_T_ 1.49 min. HPLC: 96.0% purity; R_T_ 8.13 min (X-Select CSH C18 4.6 × 150 mm 5 µm; Mobile Phase A: 0.1% TFA in Water, Mobile Phase B: Acetonitrile). HRMS (ESI⁺): Calculated for C₁₆H₁₈O₃N₄F₃S 403.1046; found 403.1043 [M+H]⁺.

### Synthesis of (*R*) and (*S*) *N*-(4-((3-(2-hydroxyethyl)piperidin-1-yl)sulfonyl)phenyl)-1-methyl-3-(trifluoromethyl)-1*H*-pyrazole-5-carboxamide (41 and 42)

To a stirred solution of **112** (200 mg, 0.54 mmol) in DCM (5 mL) was added 2-(piperidin-3-yl)ethan-1-ol (80 mg, 0.65 mmol) and Et_3_N (0.11 mL, 0.81 mmol) at 0 °C under N_2_ atmosphere and the reaction was stirred at room temperature for 16 h. The reaction mixture was quenched with cool water (10 mL) and extracted with EtOAc (2 x 10 mL). The combined organic layers were dried over Na_2_SO_4_, filtered, and concentrated under reduced pressure. The crude was further purified by flash chromatography eluted with 80% EtOAc in n-Hexane to afford the racemate (120 mg, 47.91%) which was further purified by chiral SFC to afford **41** (30 mg) and **42** (35 mg) as white solids. The absolute stereochemical configurations are unknown.

**41:** ¹H NMR (400 MHz, DMSO-d₆) δ = 10.75 (s, 1H), 8.02–7.95 (m, 2H), 7.80–7.73 (m, 2H), 7.51 (s, 1H), 4.42 (t, *J* = 5.0 Hz, 1H), 4.18 (s, 3H), 3.53–3.39 (m, 4H), 2.30–2.21 (m, 1H), 1.98 (t, *J* = 10.6 Hz, 1H), 1.72–1.60 (m, 3H), 1.51–1.40 (m, 1H), 1.38–1.22 (m, 2H), 0.93–0.80 (m, 1H) ppm. ¹³C NMR (100 MHz, DMSO-d₆) δ = 157.4, 142.8, 138.5 (q), 137.3, 130.1, 128.5, 121.1 (q), 120.2, 106.8, 58.1, 51.4, 46.4, 40.0, 36.1, 32.0, 29.4, 24.0 ppm. LCMS: 99.5% purity; *m/z* 461.3 [M+H]⁺, R_T_ 2.14 min. HPLC: 96.6% purity; R_T_ 5.15 min (BAKERBOND 1.8 µm C18 100 mm × 2.1 mm; Mobile Phase A: 0.05% TFA in Water, Mobile Phase B: 0.05% TFA in Acetonitrile). Chiral HPLC: 100.0% purity; R_T_ 10.79 min (CHIRALPAK IG 250 × 4.6 mm 5 µm; Mobile Phase A: MeOH (100%); Flow Rate: 1 mL/min; Injection Volume: 10 µL). HRMS (ESI⁺): Calculated for C₁₉H₂₄F₃N₄O₄S 461.1465; found 461.1456 [M+H]⁺.

**42:** ¹H NMR (400 MHz, DMSO-d₆) δ = 10.75 (s, 1H), 8.02–7.95 (m, 2H), 7.80–7.73 (m, 2H), 7.51 (s, 1H), 4.42 (t, *J* = 5.0 Hz, 1H), 4.18 (s, 3H), 3.53–3.39 (m, 4H), 2.30–2.21 (m, 1H), 1.98 (t, *J* = 10.6 Hz, 1H), 1.72–1.60 (m, 3H), 1.51–1.40 (m, 1H), 1.38–1.22 (m, 2H), 0.93–0.80 (m, 1H) ppm. ¹³C NMR (100 MHz, DMSO-d₆) δ = 157.4, 142.8, 138.5 (q), 137.3, 130.1, 128.5, 121.1 (q), 120.2, 106.8, 58.1, 51.4, 46.4, 40.0, 36.1, 32.0, 29.4, 24.0 ppm. LCMS: 99.2% purity; *m/z* 461.3 [M+H]⁺, R_T_ 2.14 min. HPLC: 99.1% purity; R_T_ 5.14 min (BAKERBOND 1.8 µm C18 100 mm × 2.1 mm; Mobile Phase A: 0.05% TFA in Water, Mobile Phase B: 0.05% TFA in Acetonitrile). Chiral HPLC: 100.0% purity; R_T_ 4.62 min (CHIRALPAK IG 250 × 4.6 mm 5 µm; Mobile Phase A: MeOH (100%); Flow Rate: 1.0 mL/min; Injection Volume: 10 µL). HRMS (ESI⁺): Calculated for C₁₉H₂₄F₃N₄O₄S 461.1465; found 461.1460 [M+H]⁺.

### Synthesis of (*S*)-*N*-(4-((3-(hydroxymethyl)piperidin-1-yl)sulfonyl)phenyl)-1-methyl-3-(trifluoromethyl)-1*H*-pyrazole-5-carboxamide (43)

Following the procedure described for **39** with (*S*)-piperidin-3-ylmethanol to afford **43** (85 mg, 46.7%) as a white solid. ¹H NMR (400 MHz, DMSO-d₆) δ = 10.75 (s, 1H), 7.99 (d, *J* = 8.8 Hz, 2H), 7.75 (d, *J* = 8.9 Hz, 2H), 7.55 (s, 1H), 4.56 (t, *J* = 5.3 Hz, 1H), 4.18 (s, 3H), 3.68–3.60 (m, 1H), 3.52 (d, *J* = 11.5 Hz, 1H), 3.38–3.28 (m, 1H), 3.19–3.10 (m, 1H), 2.23–2.17 (m, 1H), 1.95 (t, *J* = 10.9 Hz, 1H), 1.70–1.42 (m, 4H), 0.93–0.80 (m, 1H) ppm. LCMS: 99.0% purity; *m/z* 445.2 [M–H]⁻, R_T_ 1.79 min. HPLC: 97.3% purity; R_T_ 4.94 min (BAKERBOND 1.8 µm C18 100 mm × 2.1 mm; Mobile Phase A: 0.05% TFA in Water, Mobile Phase B: 0.05% TFA in Acetonitrile). Chiral HPLC: 99.8% purity; R_T_ 6.91 min (CHIRALPAK IH 250 × 4.6 mm 5 µm; Mobile Phase A: n-Hexane, Mobile Phase B: EtOH:MeOH (1:1); A/B: 70:30; Flow rate: 1.0 mL/min; Injection Volume: 7 µL).

### Synthesis of (*R*)-*N*-(4-((3-(hydroxymethyl)piperidin-1-yl)sulfonyl)phenyl)-1-methyl-3-(trifluoromethyl)-1*H*-pyrazole-5-carboxamide (44)

Following the procedure described for **39** with (*R*)-piperidin-3-ylmethanol to afford **44** (80 mg, 43.9%) as a white solid. ¹H NMR (400 MHz, DMSO-d₆) δ = 10.75 (s, 1H), 7.99 (d, *J* = 8.8 Hz, 2H), 7.75 (d, *J* = 8.9 Hz, 2H), 7.55 (s, 1H), 4.56 (t, *J* = 5.3 Hz, 1H), 4.18 (s, 3H), 3.68–3.60 (m, 1H), 3.52 (d, *J* = 11.5 Hz, 1H), 3.38–3.28 (m, 1H), 3.19–3.10 (m, 1H), 2.23–2.17 (m, 1H), 1.95 (t, *J* = 10.9 Hz, 1H), 1.70–1.63 (m, 2H), 1.58–1.54 (m, 1H), 1.50–1.41 (m, 1H), 0.93–0.80 (m, 1H) ppm. LCMS: 99.1% purity; *m/z* 445.2 [M–H]⁻, R_T_ 1.80 min. HPLC: 98.3% purity; R_T_ 5.06 min (BAKERBOND 1.8 µm C18 100 mm × 2.1 mm; Mobile Phase A: 0.05% TFA in Water, Mobile Phase B: 0.05% TFA in Acetonitrile). Chiral HPLC: 99.9% purity; R_T_ 5.21 min (CHIRALPAK IH 250 × 4.6 mm 5 µm; Mobile Phase A: n-Hexane, Mobile Phase B: EtOH:MeOH (1:1); A/B: 70:30; Flow Rate: 1.0 mL/min; Injection Volume: 7 µL). HRMS (ESI⁺): Calculated for C₁₈H₂₂F₃N₄O₄S 447.1308; found 447.1302 [M+H]^+^.

### Synthesis of (*S*)-*N*-(4-((3-(hydroxymethyl)piperidin-1-yl)sulfonyl)phenyl)-1-methyl-3-(trifluoromethyl)-1*H*-pyrazole-5-carboxamide (45)

Following the procedure described for **39** with (*S*)-piperidin-3-ol to afford **45** (130 mg, 73.7%) as a white solid. ¹H NMR (400 MHz, DMSO-d₆) δ = 10.75 (s, 1H), 8.02–7.96 (m, 2H), 7.80–7.72 (m, 2H), 7.55 (s, 1H), 4.96 (d, *J* = 4.4 Hz, 1H), 4.18 (s, 3H), 3.57–3.49 (m, 1H), 3.41 (dd, *J* = 3.9, 10.8 Hz, 1H), 3.29–3.25 (m, 1H), 2.38–2.28 (m, 1H), 2.18–2.09 (m, 1H), 1.72 (d, *J* = 10.4 Hz, 2H), 1.50–1.38 (m, 3H), 0.94-0.80 (m, 1H) ppm. LCMS: 98.9% purity; *m/z* 445.2 [M–H]⁻, R_T_ 1.79 min. HPLC: 97.3% purity; R_T_ 4.95 min (Column: BAKERBOND 1.8 µm C18 100 mm × 2.1 mm; Mobile Phase A: 0.05% TFA in Water; Mobile Phase B: 0.05% TFA in Acetonitrile). Chiral HPLC: 99.8% purity; R_T_ 6.91 min (Flow rate: 1 mL/min; Column: CHIRALPAK IH 250 × 4.6 mm 5 µm; Mobile Phase A: n-Hexane; Mobile Phase B: EtOH:MeOH (1:1); Program A/B: 70:30; Injection Volume: 7 µL).

### Synthesis of (*R*)-*N*-(4-((3-(hydroxymethyl)piperidin-1-yl)sulfonyl)phenyl)-1-methyl-3-(trifluoromethyl)-1*H*-pyrazole-5-carboxamide (46)

Following the procedure described for **39** with (*R*)-piperidin-3-ol to afford **46** (150 mg, 88.3%) as a white solid. ¹H NMR (400 MHz, DMSO-d₆) δ = 10.75 (s, 1H), 8.02–7.96 (m, 2H), 7.80–7.72 (m, 2H), 7.55 (s, 1H), 4.96 (d, *J* = 4.4 Hz, 1H), 4.18 (s, 3H), 3.57–3.49 (m, 1H), 3.41 (dd, *J* = 3.9, 10.8 Hz, 1H), 3.29–3.25 (m, 1H), 2.38–2.28 (m, 1H), 2.18–2.09 (m, 1H), 1.72 (br d, *J* = 10.4 Hz, 2H), 1.50–1.38 (m, 3H), 0.94–0.80 (m, 1H) ppm. LCMS: 98.6% purity; *m/z* 445.2 [M–H]⁻, R_T_ 1.80 min. HPLC: 98.6% purity; R_T_ 4.93 min (BAKERBOND 1.8 µm C18 100 mm × 2.1 mm; Mobile Phase A: 0.05% TFA in Water; Mobile Phase B: 0.05% TFA in Acetonitrile). Chiral HPLC: 99.8% purity; R_T_ 5.01 min (CHIRALPAK IH 250 × 4.6 mm 5 µm; Mobile Phase A: n-Hexane; Mobile Phase B: EtOH:MeOH (1:1); Program A/B: 70:30; Flow rate: 1 mL/min; Injection Volume: 7 µL). HRMS (ESI⁺): Calculated for C₁₇H₂₀F₃N₄O₄S 447.1308; found 447.1302 (−0.6707 ppm)

### Synthesis of (*S*)-*N*-(4-(((2-(2-hydroxyethyl)piperidin-1-yl)sulfonyl)methyl)phenyl)-1-methyl-3-(trifluoromethyl)-1*H*-pyrazole-5-carboxamide (47)

#### Step 1: Synthesis of methyl 2-(4-(1-methyl-3-(trifluoromethyl)-1H-pyrazole-5-carboxamido)phenyl)acetate

##### 113

To a stirred solution of methyl 2-(4-aminophenyl)acetate (500 mg, 3.02 mmol) in DMF (4 mL) was added N,N-Diisopropylethylamine (1.6 mL, 9.08 mmol), HATU (1.72 g, 4.54 mmol) followed by **82** (0.70 g, 3.63 mmol) at 0 °C and the reaction mixture was stirred at room temperature for 16 h. The reaction mixture was quenched with water (20 mL) and extracted with EtOAc (2 x 30 mL). Combined organic layers were dried over Na_2_SO_4_, filtered, and concentrated under reduced pressure. The crude compound was purified by flash chromatography eluted with 40% EtOAc in heptane to afford **113** (200 mg, 18.9%) as an off white solid. LCMS: *m/z* 342.1 [M+H]^+^.

#### Step 2: Synthesis of 2-(4-(1-methyl-3-(trifluoromethyl)-1H-pyrazole-5-carboxamido)phenyl)acetic acid

##### 114

To a stirred solution of **113** (200 mg, 0.58 mmol) in THF (3 mL) and H_2_O (1.5 mL) was added LiOH.H_2_O (28 mg, 1.17 mmol) at 0 °C and the reaction mixture was stirred at room temperature for 16 h. The reaction mixture was concentrated under reduced pressure to afford crude **114** (150 mg, 75.86%). The crude compound was used as such in the next step without further purification. LCMS: *m/z* 328.1 [M+H]^+^.

#### Step 3: Synthesis of 2-(4-(1-methyl-3-(trifluoromethyl)-1H-pyrazole-5-carboxamido)phenyl)acetyl chloride

##### 115

To a stirred solution of **114** (200 mg, 0.61 mmol) in DCM (3 mL) was added oxalyl chloride (0.21 mL, 2.44 mmol) and cat.DMF (0.3 mL) at 0 °C and stirred the reaction mixture at room temperature for 1 h. After completion, the reaction mixture was concentrated under reduced pressure to afford crude **115** (0.15 g, 63.2%). The crude compound was used as such in the next step without further purification.

#### Step 4: Synthesis of (S)-N-(4-(((2-(2-hydroxyethyl)piperidin-1-yl)sulfonyl)methyl)phenyl)-1-methyl-3-(trifluoromethyl)-1H-pyrazole-5-carboxamide (47)

To a stirred solution of **115** (150 mg, 0.43 mmol) in DCM (3 mL) was added K_2_CO_3_ (120 mg, 0.86 mmol) in H_2_O (1.5 mL) at 0 °C. After 5 min (*S*)-2-(2-((tert-butyldimethylsilyl)oxy)ethyl)piperidine (160 mg, 0.65 mmol) at 0 °C and the reaction mixture was allowed to room temperature and stirred for 16 h. The reaction mixture was concentrated under reduced pressure and the resulting crude was diluted with water (15 mL) and extracted with EtOAc (2 x 15 mL). Combined organic layers were dried over Na_2_SO_4_, filtered, and concentrated. The obtained crude compound was purified by prep-HPLC to afford **47** (2 mg, 1.04%) as an off white solid. ¹H NMR (400 MHz, DMSO-d₆) δ = 10.37 (s, 1H), 7.65 (d, *J* = 8.4 Hz, 2H), 7.50 (s, 1H), 7.21 (t, *J* = 8.4 Hz, 2H), 4.68–4.61 (m, 1H), 4.35–4.26 (m, 1H), 4.16 (s, 3H), 3.85–3.59 (m, 3H), 3.45–3.40 (m, 1H), 3.32–3.25 (m, 1H), 2.95 (t, *J* = 12.8 Hz, 1H), 1.87–1.74 (m, 1H), 1.62–1.41 (m, 5H), 1.23–1.14 (m, 2H) ppm. LCMS: 99.8% purity; *m/z* 473.3 [M-H]^-^, R_T_ 1.78 min. HPLC: 98.8% purity; R_T_ 6.05 min (ACE EXCEL 2 µm C18 100 mm × 3 mm; Mobile Phase A: 0.05% FA in Water; Mobile Phase B: 0.05% FA in Acetonitrile; Flow rate: 0.5 mL/min). Chiral HPLC: 99.3% purity; R_T_ 5.36 min (CHIRALPAK IK 250 × 4.6 mm 5 µm; Mobile Phase A: n-Hexane; Mobile Phase B: EtOH:MeOH (1:1); A/B: 20:80; Flow rate: 1 mL/min).

### Synthesis of (*S*)-4-((2-(2-hydroxyethyl)piperidin-1-yl)sulfonyl)-*N*-(1-methyl-3-(trifluoromethyl)-1*H*-pyrazol-5-yl)benzamide (48)

#### Step 1: Synthesis of (S)-4-((2-(2-((tert-butyldimethylsilyl)oxy)ethyl)piperidin-1-yl)sulfonyl)benzoic acid

##### 116

To a stirred solution of (*S*)-2-(2-((tert-butyldimethylsilyl)oxy)ethyl)piperidine (500 mg, 2.05 mmol) in DCM (15 mL) were added Et_3_N (1 mL) and 4-(chlorosulfonyl)benzoic acid (350 mg, 1.58 mmol) at room temperature and stirred for 16 h. The reaction mixture was quenched with H_2_O (20 mL) and filtered the precipitate and dried under vacuum. The crude was purified by flash chromatography eluted with 2% MeOH in DCM to afford crude **116** (250 mg, 36.8%) as an off white solid which was used directly in the next step. LCMS: *m/z* 428.2 [M+H]^+^.

#### Step 2: Synthesis of 2,5-dioxopyrrolidin-1-yl (S)-4-((2-(2-((tert-butyldimethylsilyl)oxy)ethyl)piperidin-1-yl)sulfonyl)benzoate

##### 117

To a solution of **116** (250 mg, 0.58 mmol) in THF (5 mL) was added N,N’-dicyclohexylcarbodiimide (100 mg, 0.47 mmol) at 0 °C. After 5 min. 1-hydroxypyrrolidine-2,5-dione (60 mg, 0.60 mmol) was added to the reaction mixture and stirred for 16 h. The reaction was concentrated under reduced pressure and the crude was purified by flash chromatography, eluted with 60 % EtOAc in Heptane to afford **117** (150 mg, 48.9%) as an off white solid. LCMS: *m/z* 525.4 [M+H]^+^.

#### Step 3 Synthesis of (S)-4-((2-(2-((tert-butyldimethylsilyl)oxy)ethyl)piperidin-1-yl)sulfonyl)-N-(1-methyl-3-(trifluoromethyl)-1H-pyrazol-5-yl)benzamide

##### 118

To a stirred solution of 1-methyl-3-(trifluoromethyl)-1*H*-pyrazol-5-amine (40 mg, 0.242 mmol) in THF (10 mL) was added NaH (60%, 30 mg, 1.0 mmol) at 0 °C. The reaction mixture was stirred at room temperature for 1 h and then **117** (100 mg, 0.19 mmol) was added and stirred for 16 h. The reaction mixture was quenched by addition of water (20 ml) and filter the precipitate and dried under vacuum. The crude was purified by flash chromatography eluted with 60% EtOAc in Heptane to afford **118** (25 mg, 22.8%) as an off white solid. LCMS: *m/z* 575.3 [M+H]^+^.

#### Step 4: Synthesis of (S)-4-((2-(2-hydroxyethyl)piperidin-1-yl)sulfonyl)-N-(1-methyl-3-(trifluoromethyl)-1H-pyrazol-5-yl)benzamide (48)

To a stirred solution of **118** (25 mg, 0.043 mmol) in THF (5 mL) was added TBAF (1M in THF, 1 mL) at 0 °C and stirred at room temperature for 2 h. The reaction mixture was concentrated under reduced pressure. The obtained crude was purified by Prep-HPLC to afford **48** (1.5 mg, 7.5%) as an off white gummy solid. ¹H NMR (400 MHz, CDCl₃) δ = 8.06–7.98 (m, 4H), 7.94 (br s, 1H), 6.60 (br s, 1H), 4.31–4.23 (m, 1H), 3.89 (s, 3H), 3.82–3.73 (m, 1H), 3.73–3.64 (m, 1H), 3.12–3.01 (m, 1H), 2.68–2.61 (m, 1H), 2.04–1.93 (m, 2H), 1.62–1.53 (m, 1H), 1.52–1.44 (m, 3H), 1.34–1.18 (m, 1H), 1.14–1.01 (m, 2H) ppm. LCMS: 96.7% purity; *m/z* 461.1 [M+H]⁺, R_T_ 1.70 min. HPLC: 97.5% purity; R_T_ 5.58 min (ACE EXCEL 2 µm C18 100 mm × 3 mm; Mobile Phase A: 0.05% TFA in Water; Mobile Phase B: 0.05% TFA in Acetonitrile; Flow Rate: 0.5 mL/min).

### Synthesis of (*S*)-*N*-(4-(((2-(2-hydroxyethyl)piperidin-1-yl)sulfonyl)methyl)phenyl)-1-methyl-3-(trifluoromethyl)-1*H*-pyrazole-5-carboxamide (49)

#### Step 1: Synthesis of (S)-2-(2-((tert-butyldimethylsilyl)oxy)ethyl)-1-((4-nitrobenzyl)sulfonyl)piperidine

##### 119

To a stirred solution of (S)-2-(2-((tert-butyldimethylsilyl)oxy)ethyl)piperidine (300 mg, 1.23 mmol) in DCM (15 mL) were added Et_3_N (500 mg, 4.89 mmol) and (4-nitrophenyl)methanesulfonyl chloride (300 mg, 1.27 mmol) at 0 °C. The reaction was stirred at room temperature for 16 h. The reaction mixture was concentrated under reduced pressure and the crude was purified by flash chromatography eluted with 40% EtOAc in Heptane to afford crude **119** (80 mg, 14.6%) as a yellow solid. LCMS: *m/z* 443.1 [M+H]^+^.

#### Step 2: Synthesis of (S)-4-(((2-(2-((tert-butyldimethylsilyl)oxy)ethyl)piperidin-1-yl)sulfonyl)methyl)aniline

##### 120

To a solution of **119** (55 mg, 0.12 mmol) in MeOH (5 mL) was added Pd/C (30 mg) and the reaction mixture stirred at room temperature under H_2_ balloon pressure for 16 h. The reaction mixture was filtered through a celite pad washed with EtOAc (2 x 15 mL) and concentrated under reduced pressure to afford **120** (40 mg, 78%) as a colorless liquid. ^1^H NMR (400 MHz, DMSO-d_6_) δ 7.01 (d, *J* = 7.8 Hz, 2H), 6.51 (d, *J* = 7.8 Hz, 2H), 5.12 (s, 2H), 4.09 (s, 2H), 3.88 - 3.83 (m, 1H), 3,60 - 3.48 (m, 2H), 3.40 - 3.35 (m, 1H), 2.86 (t, *J* = 12.7 Hz, 1H), 1.76 - 1.71 (m, 2H), 1.47 (br s, 4H), 1.24 (s, 2H), 0.86 (s, 9H), 0.03 (s, 6H) ppm.

#### Step 3: Synthesis of (S)-N-(4-(((2-(2-((tert-butyldimethylsilyl)oxy)ethyl)piperidin-1-yl)sulfonyl)methyl)phenyl)-1-methyl-3-(trifluoromethyl)-1H-pyrazole-5-carboxamide

##### 121

To a stirred solution of **120** (40 mg, 0.096 mmol) in pyridine (0.5 mL) was added **82** (20 mg, 0.103 mmol) and POCl_3_ (0.5 mL) at 0 °C. Then reaction mixture was stirred at room temperature for 2 h. The reaction mixture was diluted with water (10 mL) and extracted with 10% MeOH in DCM (2 x 20 mL). The combined organic layers were dried over the Na_2_SO_4_ and concentrated under reduced pressure to afford **121** (30 mg, 58.12%) as a colorless gummy solid. LCMS: *m/z* 587.2 [M- H]^-^.

#### Step 4: Synthesis of (S)-N-(4-(((2-(2-hydroxyethyl)piperidin-1-yl)sulfonyl)methyl)phenyl)-1-methyl-3-(trifluoromethyl)-1H-pyrazole-5-carboxamide (49)

To a stirred solution of **121** (30 mg, 0.056 mmol) in THF (5 mL) was added Tetrabutylammonium Fluoride (1M in THF) (0.3 mL) at 0 °C. The reaction mixture was allowed to stir at room temperature for 16 h. The reaction was concentrated under reduced pressure and the resultant crude was further purified by Prep-HPLC to afford **49** (7 mg, 26.2%) as an off white solid. ¹H NMR (400 MHz, DMSO-d₆) δ = 10.45 (s, 1H), 7.72 (d, *J* = 8.5 Hz, 2H), 7.52 (s, 1H), 7.41 (d, *J* = 8.6 Hz, 2H), 4.43–4.38 (m, 1H), 4.35 (s, 2H), 4.17 (s, 3H), 3.92–3.85 (m, 1H), 3.46–3.38 (m, 3H), 2.91 (t, *J* = 12.4 Hz, 1H), 1.82–1.63 (m, 2H), 1.55–1.45 (m, 5H), 1.38–1.26 (m, 1H) ppm. LCMS: 97.5% purity; *m/z* 473.31 [M– H]⁻, R_T_ 1.78 min. HPLC: 98.8% purity; R_T_ 6.05 min (ACE EXCEL 2 µm C18 100 mm × 3 mm; Mobile Phase A: 0.05% FA in Water; Mobile Phase B: 0.05% FA in Acetonitrile; Flow Rate: 0.5 mL/min). Chiral HPLC: 99.3% purity; R_T_ 5.35 min (CHIRALPAK IK 250 × 4.6 mm 5 µm; Mobile Phase A: n-Hexane; Mobile Phase B: EtOH:MeOH (1:1); A/B: 50:50; Flow rate: 1 mL/min).

### Synthesis of (*S*)-1-(4-((2-(2-hydroxyethyl)piperidin-1-yl)sulfonyl)phenyl)-3-(1-methyl-3-(trifluoromethyl)-1*H*-pyrazol-5-yl)urea (50)

#### Step 1: Synthesis of (S)-2-(1-((4-nitrophenyl)sulfonyl)piperidin-2-yl)ethan-1-ol

##### 122

To a solution of 2-[(2*S*)-2-piperidyl]ethanol (1 g, 7.74 mmol) in DCM (15 mL) were added Et_3_N (2.2 mL, 15.48 mmol) and 4-nitrobenzenesulfonyl chloride (1.90 g, 7.74 mmol) at 0 °C and the reaction mixture was stirred at room temperature for 16 h. The reaction mixture was quenched with water (30 mL) and extracted with DCM (2 x 20 mL). Combined organic layers were dried over Na_2_SO_4_, filtered, and concentrated under reduced pressure. The obtained crude compound was purified by flash chromatography eluted with 60% EtOAc in Heptane to afford **122** (900 mg, 34.40%) as an off white solid.

#### Step 2: Synthesis of (S)-2-(1-((4-nitrophenyl)sulfonyl)piperidin-2-yl)ethyl acetate

##### 123

To a stirred solution of **122** (900 mg, 2.86 mmol) in DCM (10 mL) were added Et_3_N (1.2 mL, 8.59 mmol), 4-dimethylaminopyridine (35 mg, 0.28 mmol) and acetic anhydride (0.55 mL, 5.72 mmol) at 0 °C. The reaction mixture was stirred at room temperature for 1 h The reaction mixture was quenched with water (20 mL) and extracted with DCM (2 x 20 mL). Combined organic layers were dried over Na_2_SO_4_, filtered, and concentrated under reduced pressure. The crude compound was purified by flash chromatography eluted with 40% EtOAc in Heptane. Pure fractions were collected and concentrated under reduced pressure to afford **123** (1 g, 97.04%) as a white solid. LCMS: *m/z* 357.2 [M+H]^+^.

#### Step 3: Synthesis of (S)-2-(1-((4-aminophenyl)sulfonyl)piperidin-2-yl)ethyl acetate

##### 124

To a stirred solution of **123** (1.0 g, 2.8 mmol) in MeOH (20 mL) was added Pd/C (200 mg, 1.8 mmol) at room temperature and stirred under H_2_ atmosphere for 16 h. The reaction mixture was filtered through a celite pad washed MeOH (2 x 20 mL), The filtrate was concentrated under reduced pressure and the crude compound was purified by flash chromatography eluted with 80% EtOAc in Heptane. Pure fractions were collected and concentrated under reduced pressure to afford **124** (900 mg, 93%) as a brown liquid. LCMS: *m/z* 327.4 [M+H]^+^.

#### Step 4: Synthesis of (S)-2-(1-((4-(3-(1-methyl-3-(trifluoromethyl)-1H-pyrazol-5-yl)ureido)phenyl)sulfonyl)piperidin-2-yl)ethyl acetate

##### 125

To a stirred solution of **124** (200 mg, 0.61 mmol) in THF (4 mL) was added *N,N*-diisopropylethylamine (0.32 mL, 1.83 mmol), triphosgene (280 mg, 0.91 mmol) and 2-methyl-5-(trifluoromethyl)pyrazol-3-amine (200 mg, 1.22 mmol) at 0 °C and the reaction mixture was stirred at room temperature for 16 h. The reaction mixture was quenched with water (5 mL) and extracted with ethyl acetate (2x 10 mL). Combined organic layers were dried over Na_2_SO_4_, filtered, and concentrated under reduced pressure. The crude compound was purified by Prep-HPLC to afford **125** (25 mg, 7.65%) as an off white solid. LCMS: *m/z* 518.0 [M+H]^+^.

#### Step 5: Synthesis of (S)-1-(4-((2-(2-hydroxyethyl)piperidin-1-yl)sulfonyl)phenyl)-3-(1-methyl-3-(trifluoromethyl)-1H-pyrazol-5-yl)urea (50)

To a stirred solution of **125** (20 mg, 0.038 mmol) in MeOH (5 mL) was added K_2_CO_3_ (10 mg, 0.07 mmol). The reaction mixture was stirred at room temperature for 3 h. The reaction mixture was concentrated under reduced pressure and the crude was diluted with water and extracted with EtOAc (2 x 15 mL). Combined organic layers were dried over Na_2_SO_4_, filtered, and concentrated under reduced pressure. The obtained crude compound was purified by flash chromatography by eluted with 4% MeOH in DCM. Pure fractions were collected and concentrated under reduced pressure to afford **50** (6 mg, 32%) as an off white solid. ¹H NMR (400 MHz, DMSO-d₆) δ = 9.91–9.76 (m, 1H), 9.57–9.36 (m, 1H), 7.75–7.64 (m, 4H), 6.60 (s, 1H), 4.42–4.36 (m, 1H), 4.09–4.00 (m, 1H), 3.78 (s, 3H), 3.67–3.58 (m, 1H), 3.40–3.28 (m, 2H), 3.01–2.91 (m, 1H), 1.71–1.57 (m, 2H), 1.50–1.34 (m, 4H), 1.32–1.18 (m, 1H), 1.13–1.02 (m, 1H) ppm. LCMS: 98.1% purity; *m/z* 476.2 [M+H]⁺, R_T_ 1.69 min. HPLC: 97.2% purity; R_T_ 5.50 min (ACE EXCEL 2 µm C18 100 mm × 3 mm; Mobile Phase A: 0.05% TFA in Water; Mobile Phase B: 0.05% TFA in Acetonitrile; Flow rate: 0.5 mL/min). Chiral HPLC: 98.1% purity; R_T_ 4.47 min (CHIRALPAK IK 250 × 4.6 mm 5 µm; Mobile Phase A: n-Hexane; Mobile Phase B: EtOH:MeOH (1:1); A/B: 20:80; Flow rate: 1 mL/min).

### Synthesis of (*S*)-*N*-(4-((2-(2-hydroxyethyl)piperidin-1-yl)sulfonyl)benzyl)-1-methyl-3-(trifluoromethyl)-1*H*-pyrazole-5-carboxamide (51)

#### Step 1: Synthesis of (S)-4-((2-(2-hydroxyethyl)piperidin-1-yl)sulfonyl)benzonitrile

##### 126

To a stirred solution of (*S*)-2-(piperidin-2-yl)ethan-1-ol (600 mg, 4.64 mmol) and 4-cyanobenzenesulfonyl chloride (0.93 g, 4.64 mmol) in DCM (6 mL) was added Et_3_N (2.0 mL, 13.93 mmol) at 0 °C and the reaction mixture was stirred at room temperature for 16 h. The reaction mixture was quenched with water (10 mL) and extracted with DCM (2x 10 mL). Combined organic layers were dried over Na_2_SO_4_, filtered and concentrated under reduced pressure to afford **126** (650 mg, 47.07%) as yellow liquid. LCMS: *m/z* 295.1 [M+H]^+^.

#### Step 2: Synthesis of (S)-2-(1-((4-cyanophenyl)sulfonyl)piperidin-2-yl)ethyl acetate

##### 127

To a stirred solution of **126** (600 mg, 2.03 mmol) in DCM (5 mL) were added Et_3_N (0.86 mL, 6.114 mmol), acetic anhydride (0.23 mL, 2.44 mmol) and followed by 4-Dimethylaminopyridine (2.5 mg, 0.02 mmol) at 0° C and the reaction mixture was stirred at room temperature for 1 h. The reaction mixture was concentrated under reduced pressure and the resultant crude was purified by flash chromatography eluted with 30% EtOAc in Heptane. Pure fractions were evaporated under reduced pressure to afford **127** (660 mg, 96.2%) as a yellow liquid. LCMS: *m/z* 337.2 [M+H]^+^.

#### Step 3: Synthesis of (S)-2-(1-((4-(aminomethyl)phenyl)sulfonyl)piperidin-2-yl)ethan-1-ol

##### 128

To a solution of **127** (200 mg, 0.6 mmol) in MeOH (5 mL) was added Raney Nickel (50 mg) and the reaction mixture stirred at room temperature under hydrogen balloon pressure (∼20 psi) for 4 h. Progress of The reaction mixture was filtered through celite pad, filtrate was concentrated under reduced pressure to afford **128** (150 mg, 74.1%). Crude was used as such in the next step without further purification. LCMS: *m/z* 299.1 [M+H]^+^.

#### Step 4: Synthesis of (S)-N-(4-((2-(2-hydroxyethyl)piperidin-1-yl)sulfonyl)benzyl)-1-methyl-3-(trifluoromethyl)-1H-pyrazole-5-carboxamide (51)

To a stirred solution of **128** (0.16 g, 0.56 mmol) in DCM (4 mL) was added **110** (100 mg, 0.47 mmol) and Et_3_N (0.13 mL, 0.94 mmol) at 0 °C and the reaction mixture was stirred at room temperature for 16 h. The reaction mixture was quenched with water (10 mL) and extracted with DCM (2 x 10 mL). Combined organic layers were dried over Na_2_SO_4_, filtered, and concentrated under reduced pressure. The obtained crude was purified by flash chromatography eluted with 90% EtOAc in Heptane. Pure fractions were collected and concentrated under reduced pressure to afford **51** (50 mg, 21.9%) as a white solid. ¹H NMR (400 MHz, DMSO-d₆) δ = 9.31 (t, *J* = 5.9 Hz, 1H), 7.78 (d, *J* = 8.4 Hz, 2H), 7.52 (d, *J* = 8.3 Hz, 2H), 7.38 (s, 1H), 4.55 (d, *J* = 6.0 Hz, 2H), 4.40 (t, *J* = 5.0 Hz, 1H), 4.15 (s, 3H), 4.12–4.05 (m, 1H), 3.68–3.60 (m, 1H), 3.40–3.34 (m, 2H), 3.02–2.92 (m, 1H), 1.72–1.58 (m, 2H), 1.50–1.33 (m, 4H), 1.30–1.18 (m, 1H), 1.13–0.99 (m, 1H) ppm. LCMS: 98.3% purity; *m/z* 475.1 [M+H]⁺, R_T_ 2.37 min. HPLC: 99.8% purity; R_T_ 5.90 min (XSelect CSH C18 2.5 µm 100 mm × 3 mm; Mobile Phase A: 0.05% TFA in Water; Mobile Phase B: 0.05% TFA in Acetonitrile; Flow Rate: 0.5 mL/min). Chiral HPLC: 100.0% purity; R_T_ 5.84 min (CHIRALPAK IK 250 × 4.6 mm 5 µm; Mobile Phase A: n-Hexane; Mobile Phase B: EtOH:MeOH (1:1); A/B: 50:50; Flow rate: 1 mL/min).

### Synthesis of (*S*)-*N*-(4-((2-(2-hydroxyethyl)piperidin-1-yl)sulfonyl)phenyl)-*N*,1-dimethyl-3-(trifluoromethyl)-1*H*-pyrazole-5-carboxamide (52)

#### Step 1: Synthesis of (S)-2-(1-((4-(methylamino)phenyl)sulfonyl)piperidin-2-yl)ethyl acetate

##### 129

To a stirred solution of **124** (200 mg, 0.61 mmol) and formaldehyde (99 mg, 1.225 mmol) in 1,2-dichloroethane (8 mL) was added acetic acid (0.003 mL, 0.06 mmol) at room temperature. After 1 h sodium cyanoborohydride (80 mg, 1.22 mmol) was added and stirred for 16 h. The reaction mixture was quenched with water (20 mL) and extracted with ethyl acetate (2 x 20 mL). Combined organic layers were dried over Na_2_SO_4_, filtered, and concentrated under reduced pressure. The crude compound was purified by flash chromatography eluted with 35% EtOAc in Heptane to afforded **129** (60 mg, 27%) as yellow liquid. LCMS: *m/z* 341.1 [M+H]^+^.

#### Step 2: Synthesis of (S)-2-(1-((4-(N,1-dimethyl-3-(trifluoromethyl)-1H-pyrazole-5-carboxamido)phenyl)sulfonyl)piperidin-2-yl)ethyl acetate

##### 130

To a stirred solution of **129** (60 mg, 0.17 mmol) in pyridine (1.5 mL) was added **82** (40 mg, 0.21 mmol) and phosphoryl chloride (0.6 mL, 6 mmol) at 0 °C and stirred at room temperature for 2 h. The reaction mixture was quenched with cool water (15 mL) and extracted with ethyl acetate (2x 15 mL). Combined organic layers were dried over Na_2_SO_4_, filtered, and concentrated under reduced pressure. The crude compound was purified by flash chromatography to afford **130** (70 mg, 71.5%). LCMS: *m/z* 517.2 [M+H]^+^.

#### Step 3: Synthesis of (S)-N-(4-((2-(2-hydroxyethyl)piperidin-1-yl)sulfonyl)phenyl)-N,1-dimethyl-3-(trifluoromethyl)-1H-pyrazole-5-carboxamide (52)

To a stirred solution of **130** (20 mg, 0.038 mmol) in MeOH (1 mL) were added KMnO_4_ (18 mg, 0.11 mmol) and iodotrimethylsilane (0.07 mg, 0.004 mmol) at 0 °C and stirred at room temperature for 16 h. progress of the reaction was monitored by the TLC. After completion, the reaction mixture was quenched with water (5 mL) and extracted with ethyl acetate (3 x 10 mL). Combined organic layers were dried over Na_2_SO_4_, filtered, and concentrated under reduced pressure. The crude compound was further purified by flash chromatography eluted with 70% EtOAc in Heptane. Pure fractions were collected and concentrated under reduced pressure afforded **52** (10 mg, 53.8%) as a white solid. ¹H NMR (400 MHz, DMSO-d₆) δ = 7.79 (d, *J* = 8.5 Hz, 2H), 7.55 (d, *J* = 8.5 Hz, 2H), 6.18 (br s, 1H), 4.40 (t, *J* = 5.0 Hz, 1H), 4.12–4.05 (m, 1H), 4.03 (s, 3H), 3.64 (dd, *J* = 2.9, 14.6 Hz, 1H), 3.42 (s, 3H), 3.40–3.34 (m, 2H), 3.01–2.90 (m, 1H), 1.74–1.53 (m, 2H), 1.47–1.29 (m, 4H), 1.17–1.05 (m, 1H), 0.98–0.84 (m, 1H) ppm. LCMS: 99.3% purity; *m/z* 475.1 [M+H]⁺, R_T_ 2.15 min. HPLC: 99.7% purity; R_T_ 5.79 min (XSelect CSH C18 2.5 µm 100 mm × 3 mm; Mobile Phase A: 0.05% TFA in Water; Mobile Phase B: 0.05% TFA in Acetonitrile; Flow Rate: 0.5 mL/min). Chiral HPLC: 99.8% purity; R_T_ 5.73 min (CHIRALPAK IC 250 × 4.6 mm 5 µm; Mobile Phase A: n-Hexane; Mobile Phase B: EtOH:MeOH (1:1); A/B: 50:50; Flow rate: 1 mL/min).

### Synthesis of (*S*)-*N*-(4-((2-(2-hydroxyethyl)piperidin-1-yl)sulfonyl)phenyl)-2-(1-methyl-3-(trifluoromethyl)-1*H*-pyrazol-5-yl)acetamide (53)

#### Step 1: Synthesis of (S)-2-(1-((4-(2-(1-methyl-3-(trifluoromethyl)-1H-pyrazol-5-yl)acetamido)phenyl)sulfonyl)piperidin-2-yl)ethyl acetate

##### 131

To a stirred solution of **124** (100 mg, 0.30 mmol) in pyridine (2 mL) were added 2-(1-methyl-3-(trifluoromethyl)-1H-pyrazol-5-yl)acetic acid (80 mg, 0.36 mmol) and phosphoryl chloride (0.5 mL, 5 mmol) at 0 °C and stirred at room temperature for 2 h. The reaction mixture was quenched with cool water (15 mL) and extracted with ethyl acetate (2x 15 mL). Combined organic layers were dried over Na_2_SO_4_, filtered and concentrated under reduced pressure to afford crude **131** (35 mg, 56.0%). The crude was used as such in the next step without further purification. LCMS: *m/z* 517.2 [M+H]^+^.

#### Step 2: Synthesis of (S)-N-(4-((2-(2-hydroxyethyl)piperidin-1-yl)sulfonyl)phenyl)-2-(1-methyl-3-(trifluoromethyl)-1H-pyrazol-5-yl)acetamide (53)

To a stirred solution of **131** (70 mg, 0.13 mmol) in MeOH (3 mL) was added K_2_CO_3_ (37 mg, 0.27 mmol) at 0 °C and stirred at room temperature for 3 h. The reaction mixture was quenched with water (5 mL) and extracted with ethyl acetate (2x 10 mL). Combined organic layers were dried over Na_2_SO_4_, filtered, and concentrated under reduced pressure. The crude compound was purified by flash chromatography eluted with 90% EtOAc in Heptane. Pure fractions were collected and concentrated under reduced pressure to afford **53** (2.0 mg, 3%) as an orange color solid. ¹H NMR (400 MHz, DMSO-d₆) δ = 10.66 (s, 1H), 7.81–7.73 (m, 4H), 6.64 (s, 1H), 4.41–4.36 (m, 1H), 4.10–4.02 (m, 1H), 3.97 (s, 2H), 3.87 (s, 3H), 3.66–3.61 (m, 1H), 3.35 (d, *J* = 6.5 Hz, 2H), 3.01–2.91 (m, 1H), 1.70–1.55 (m, 2H), 1.48–1.34 (m, 4H), 1.28–1.15 (m, 1H), 1.10–0.98 (m, 1H) ppm. LCMS: 98.6% purity; *m/z* 475.1 [M+H]⁺, R_T_ 2.16 min. HPLC: 97.9% purity; R_T_ 4.76 min (BAKERBOND 1.8 µm C18 100 mm × 2.1 mm; Mobile Phase A: 0.05% FA in Water; Mobile Phase B: 0.05% FA in Acetonitrile; Flow Rate: 0.5 mL/min). Chiral HPLC: 99.4% purity; R_T_ 4.47 min (CHIRALPAK IK 250 × 4.6 mm 5 µm; Mobile Phase A: n-Hexane; Mobile Phase B: EtOH:MeOH (1:1); A/B: 20:80; Flow rate: 1 mL/min).

### Synthesis of (*S*)-*N*-(4-(2-(2-hydroxyethyl)piperidine-1-carbonyl)phenyl)-1-methyl-3-(trifluoromethyl)-1*H*-pyrazole-5-carboxamide (54)

#### Step 1: Synthesis of methyl 4-(1-methyl-3-(trifluoromethyl)-1H-pyrazole-5-carboxamido)benzoate

##### 132

To a stirred solution of **82** (0.77 g, 3.96 mmol) in anhydrous pyridine (5 mL) was added Phosphoryl trichloride (1.01 g, 6.61 mmol) at 0 °C. The reaction mixture was stirred for 5 min, then Methyl 4-aminobenzoate (500 mg, 3.308 mmol) was added and the reaction mixture was stirred for 16 h at RT. The reaction was quenched with ice cold water and extracted with EtOAc (x 2). The combined organic layer was dried over Na_2_SO_4_ and concentrated under reduced pressure. The crude product was purified by combi flash (silica gel) eluted with 10% EtOAc in Heptane to afford **132** (450 mg, 41.57%) as a white solid. ^1^H NMR (400 MHz, DMSO-d_6_) δ = 10.67 (s, 1H), 7.98 (d, *J* = 8.8 Hz, 2H), 7.87 (d, *J* = 8.8 Hz, 2H), 7.55 (s, 1H), 4.17 (s, 3H), 3.84 (s, 3H) ppm.

#### Step 2: Synthesis of 4-(1-methyl-3-(trifluoromethyl)-1H-pyrazole-5-carboxamido)benzoic acid

##### 133

To a stirred solution of **132** (450 mg, 1.37 mmol) in THF:H_2_O (2:1) (7 mL) was added LiOH.H_2_O (0.12 g, 2.75 mmol) at 0 °C. The reaction mixture was stirred at RT for 16 h. After completion (monitored by TLC) the reaction mixture was evaporated, diluted with water washed with diethyl ether solvent. Aq. layer was acidified with 1N HCl and the resulting solid was filtered and dried under reduced pressure to afford **133** (350 mg, 81.3%) as an off white solid. LCMS: *m/z* 314.1 [M+H]^+^.

#### Step 3: Synthesis of (S)-N-(4-(2-(2-hydroxyethyl)piperidine-1-carbonyl)phenyl)-1-methyl-3-(trifluoromethyl)-1H-pyrazole-5-carboxamide (54)

To a stirred solution of **133** (200 mg, 0.63 mmol) in DMF (2 mL) were added N,N-Diisopropylethylamine (0.24 g, 1.91 mmol) and HATU (0.36 g, 0.95 mmol) at RT. The reaction mixture was stirred for 5 min, then (S)-2-(piperidin-2-yl)ethan-1-ol ( 99 mg, 0.76 mmol) was added and the reaction mixture was stirred for 12 h at RT. The reaction progress was monitored by TLC. After completion, the reaction mixture was quenched with ice cold water and extracted with EtOAc (twice). The combined organic layer was dried over Na_2_SO_4_ and concentrated under reduced pressure to get crude. Crude was further purified by combi flash eluted with 60-90% EtOAc in Heptane to afford **54** (220 mg, 81.1%) as an off white solid. ¹H NMR (400 MHz, DMSO-d₆) δ = 10.53 (s, 1H), 7.77 (d, *J* = 8.6 Hz, 2H), 7.52 (s, 1H), 7.37 (d, *J* = 8.5 Hz, 2H), 4.36 (br s, 1H), 4.17 (s, 3H), 3.51–3.30 (m, 2H), 3.10–2.89 (m, 1H), 2.59–2.45 (m, 2H), 1.96–1.84 (m, 1H), 1.74–1.51 (m, 6H), 1.44–1.30 (m, 1H) ppm. LCMS: 99.4% purity; *m/z* 425.3 [M+H]⁺, R_T_ 1.70 min. HPLC: 99.3% purity; R_T_ 4.84 min (BAKERBOND 1.8 µm C18 100 mm × 2.1 mm; Mobile Phase A: 0.05% FA in Water; Mobile Phase B: 0.05% FA in Acetonitrile; 80/20; Flow Rate: 0.5 mL/min). Chiral HPLC: 98.9% purity; R_T_ 4.73 min (CHIRALPAK IK 250 × 4.6 mm 5 µm; Mobile Phase A: n-Hexane; Mobile Phase B: EtOH:MeOH (1:1); A/B: 20:80; Flow rate: 1 mL/min).

### Synthesis of (*R*)-*N*-(4-(2-(2-hydroxyethyl)piperidine-1-carbonyl)phenyl)-1-methyl-3-(trifluoromethyl)-1*H*-pyrazole-5-carboxamide (55)

To a stirred solution of **133** (80 mg, 0.26 mmol) in DMF (2 mL) were added N,N-Diisopropylethylamine (0.14 mL, 0.77 mmol) and HATU (0.14 g, 0.38 mmol) at RT. The reaction mixture was stirred for 5 min, then (*R*)-2-(piperidin-2-yl)ethan-1-ol (66 mg, 0.51 mmol) was added and the reaction mixture was stirred for 12 h at RT. The reaction mixture was quenched with ice cold water and extracted with EtOAc (twice). The combined organic layer was dried over Na_2_SO_4_ and concentrated under reduced pressure to get crude. Crude was further purified by combi flash eluted with 60-90% EtOAc in Heptane to afford **55** (50 mg, 46%) as an off white solid. ¹H NMR (400 MHz, CDCl₃) δ = 8.33–8.15 (m, 1H), 7.66–7.49 (m, 2H), 7.44–7.33 (m, 2H), 7.14–7.06 (m, 1H), 5.02–4.87 (m, 1H), 4.27 (s, 3H), 3.75–3.60 (m, 2H), 3.55–3.44 (m, 1H), 3.04–2.90 (m, 1H), 2.15–2.03 (m, 1H), 2.00–1.80 (m, 4H), 1.75–1.60 (m, 2H), 1.60–1.42 (m, 2H) ppm. LCMS: 98.9% purity; *m/z* 423.3 [M-H]^-^, R_T_ 2.03 min. HPLC: 98.9% purity; R_T_ 4.81 min (Mobile Phase A: 0.05% TFA in Water; Mobile Phase B: 0.05% TFA in Acetonitrile; Flow Rate: 0.5 mL/min). Chiral HPLC: 99.8% purity; R_T_ 9.06 min (CHIRALPAK IK 250 × 4.6 mm 5 µm; Mobile Phase A: n-Hexane; Mobile Phase B: EtOH:MeOH (1:1); A/B: 20:80; Flow rate: 1 mL/min).

### Synthesis of (*S*)-*N*-(2-fluoro-4-((2-(2-hydroxyethyl)piperidin-1-yl)sulfonyl)phenyl)-1-methyl-3-(trifluoromethyl)-1*H*-pyrazole-5-carboxamide (56)

#### Step 1: Synthesis of (S)-2-(1-((3-ffuoro-4-nitrophenyl)sulfonyl)piperidin-2-yl)ethan-1-ol

##### 134

To a stirred solution of (S)-2-(piperidin-2-yl)ethan-1-ol (300 mg, 2.32 mmol) and 3-fluoro-4-nitro-benzenesulfonyl chloride (550 mg, 2.32 mmol) in DCM (5 mL) was added Et_3_N (0.98 mL, 6.965 mmol) at 0 °C. Reaction mixture was stirred at room temperature for 16 h. The reaction, the reaction mixture was quenched with water (10 mL) and extracted with DCM (2x 10 mL). Combined organic layers were dried over Na_2_SO_4_, filtered, and concentrated under reduced pressure. Crude compound was purified by flash chromatography eluted with 60% EtOAc in Heptane. Pure fractions were collected and concentrated under reduced pressure to afford **134** (310 mg, 40.1%) as a white solid. LCMS: *m/z* 333.1 [M+H]^+^.

#### Step 2: Synthesis of (S)-2-(1-((3-fluoro-4-nitrophenyl)sulfonyl)piperidin-2-yl)ethyl acetate

##### 135

To a stirred solution of **134** (310 mg, 0.93 mmol) in DCM (4 mL) were added Et_3_N (0.40 mL, 2.79 mmol), acetic anhydride (0.098 mL, 1.02 mmol) and 4-Dimethylaminopyridine (0.011 g, 0.093 mmol) at 0 °C. Reaction mixture was stirred at room temperature for 1 h. After completion, the reaction mixture was concentrated under reduced pressure and the obtained crude compound was purified by flash chromatography eluted with 30% EtOAc in Heptane to afford **135** (300 mg, 85.9%) as yellow liquid. LCMS: *m/z* 375.2 [M+H]^+^.

#### Step 3: Synthesis of (S)-2-(1-((4-amino-3-fluorophenyl)sulfonyl)piperidin-2-yl)ethyl acetate

##### 136

To a solution of **135** (300 mg, 0.80 mmol) in MeOH (6 mL) was added Pd/C (60 mg, 0.535 mmol) at room temperature. The reaction mixture was stirred under a hydrogen atmosphere (10 psi) for 4 h. The reaction mixture was filtered through a celite pad washed with EtOAc and the filtrate was concentrated under reduced pressure to afford crude **136** (180 mg, 65.2%). The crude was used as such in the next step without any further purification. LCMS: *m/z* 345.2 [M+H]^+^.

#### Step 4: Synthesis of (S)-2-(1-((3-fluoro-4-(1-methyl-3-(trifluoromethyl)-1H-pyrazole-5-carboxamido)phenyl)sulfonyl)piperidin-2-yl)ethyl acetate

##### 137

To a stirred solution of **82** (110 mg, 0.57 mmol) in pyridine (2 mL) was added POCl_3_ (0.24 mL, 2.61 mmol) at 0 °C and followed by **136** (180 mg, 0.522 mmol). The reaction mixture was stirred at room temperature under N2 for 16 h. The reaction mixture was quenched with water (10 mL) and extracted with DCM (2x 10 mL). Combined organic layers were dried over Na_2_SO_4_, filtered, and concentrated under reduced pressure. The crude compound was purified by flash chromatography eluted with 70% EtOAc in Heptane. Pure fractions were collected and concentrated under reduced pressure to afford crude **137** (120 mg, 44.11%) as yellow syrup. LCMS: *m/z* 521.3 [M+H]^+^.

#### Step 5: Synthesis of (S)-N-(2-fluoro-4-((2-(2-hydroxyethyl)piperidin-1-yl)sulfonyl)phenyl)-1-methyl-3-(trifluoromethyl)-1H-pyrazole-5-carboxamide (56)

To a stirred solution of **137** (120 mg, 0.23 mmol) in MeOH (2 mL) were added K_2_CO_3_ (95 mg, 0.69 mmol) at 0 °C. The reaction mixture was allowed to room temperature and stirred for 3 h under N_2_. The reaction mixture was concentrated under reduced pressure and the crude compound was purified by flash chromatography eluted with 70% to 80% EtOAc in Heptane. Pure fractions were collected and concentrated under reduced pressure afforded **56** (29 mg, 26.3%) as an off white solid. ¹H NMR (400 MHz, DMSO-d₆) δ = 10.58 (s, 1H), 7.99–7.90 (m, 1H), 7.78 (dd, *J* = 1.9, 10.1 Hz, 1H), 7.74–7.68 (m, 1H), 7.57 (s, 1H), 4.42 (t, *J* = 5.1 Hz, 1H), 4.17 (s, 3H), 4.15–4.09 (m, 1H), 3.71 (dd, *J* = 3.5, 13.8 Hz, 1H), 3.41–3.33 (m, 2H), 3.05–2.98 (m, 1H), 1.70–1.63 (m, 2H), 1.54–1.37 (m, 4H), 1.33–1.21 (m, 1H), 1.15–1.03 (m, 1H) ppm. LCMS: 96.1% purity; *m/z* 479.2 [M+H]⁺, R_T_ 1.82 min. HPLC: 97.2% purity; R_T_ 6.15 min (XSelect CSH C18 2.5 µm 100 mm × 3 mm; Mobile Phase A: 0.05% TFA in Water; Mobile Phase B: 0.05% TFA in Acetonitrile; Flow Rate: 0.5 mL/min). Chiral HPLC: 98.1% purity; R_T_ 5.96 min (CHIRALPAK IH 250 × 4.6 mm 5 µm; Mobile Phase A: n-Hexane; Mobile Phase B: EtOH:MeOH (1:1); A/B: 50:50; Flow rate: 1 mL/min).

### Synthesis of (*S*)-*N*-(4-((2-(2-hydroxyethyl)piperidin-1-yl)sulfonyl)-3,5-dimethylphenyl)-1-methyl-3-(trifluoromethyl)-1*H*-pyrazole-5-carboxamide (57)

#### Step 1: Synthesis of (S)-2-(1-((2,6-dimethyl-4-nitrophenyl)sulfonyl)piperidin-2-yl)ethan-1-ol

##### 138

To a solution of (S)-2-(piperidin-2-yl)ethan-1-ol (**SM**) (60 mg, 0.46 mmol) in DCM (5 mL) were added Et_3_N (0.2 mL, 1 mmol) and 2,6-dimethyl-4-nitro-benzenesulfonyl chloride (**compd-A**) (90 mg, 0.360 mmol) at 0 °C and stirred at room temperature for 16 h. The reaction mixture was quenched with water (10 mL) and extracted with DCM (2x 10 mL). Combined organic layers were dried over Na_2_SO_4_, filtered, and concentrated under reduced pressure. The obtained crude compound was purified by flash chromatography eluted with 40% EtOAc in Heptane to afford **138** (65 mg, 52.6%) as colorless liquid. LCMS: *m/z* 343.1 [M+H]^+^.

#### Step 2: Synthesis of (S)-2-(1-((2,6-dimethyl-4-nitrophenyl)sulfonyl)piperidin-2-yl)ethyl acetate

##### 138

To a stirred solution of **138** (65 mg, 0.19 mmol) in DCM (5 mL) was added Et_3_N (0.2 mL) at 0°C. After 5 min. acetic anhydride (40 mg, 0.38 mmol) and 4-dimethylaminopyridine (2 mg, 0.01 mmol) was added to the reaction mixture and stirred at RT for 16 h. The reaction mixture was concentrated under reduced pressure. The crude was dissolved in water (30 mL) and extracted with DCM (2 x 30 mL). Combined organic layers were dried over Na_2_SO_4_, filtered, and concentrated afforded **139** (65 mg, 89%) as colorless liquid. LCMS: *m/z* 385.2 [M+H]^+^.

#### Step 3: Synthesis of (S)-2-(1-((4-amino-2,6-dimethylphenyl)sulfonyl)piperidin-2-yl)ethyl acetate

##### 140

To a stirred solution of **138** (65 mg, 0.19 mmol) in EtOAc (5 mL) was added Pd/C (30 mg) and reaction mixture stirred at 25 °C under H2 balloon pressure for 16 h. The reaction mixture was filtered through celite pad washed with Ethyl acetate (15 mL) and concentrated under reduced pressure to afford **140** (60 mg, 89.1%) as colorless liquid. LCMS: *m/z* 355.2 [M+H]^+^.

#### Step 4: Synthesis of (S)-2-(1-((2,6-dimethyl-4-(1-methyl-3-(trifluoromethyl)-1H-pyrazole-5-carboxamido)phenyl)sulfonyl)piperidin-2-yl)ethyl acetate

##### 141

To a stirred solution of **82** (10 mg, 0.05mmol) and **140** (20 mg, 0.05 mmol) in pyridine (0.2 mL) was added phosphoryl chloride (0.2 mL, 2 mmol) at 0 °C and allowed to stir at room temperature for 16 h. The reaction mixture was concentrated under reduced pressure and the obtained crude was purified by flash chromatography eluted with 40% EtOAc in Heptane to afford **141** (15 mg, 50.1%) as colorless liquid. LCMS: *m/z* 531.3 [M+H]^+^.

#### Step 5: Synthesis of (S)-N-(4-((2-(2-hydroxyethyl)piperidin-1-yl)sulfonyl)-3,5-dimethylphenyl)-1-methyl-3-(trifluoromethyl)-1H-pyrazole-5-carboxamide (57)

To a stirred solution of **141** (15 mg, 0.028 mmol) in MeOH (3 mL) was added K_2_CO_3_ (10 mg, 0.072 mmol) at 0 °C and the reaction mixture was stirred at room temperature for 16 h. The reaction was concentrated under reduced pressure to get crude. The crude was purified by flash chromatography eluted with 2-5% MeOH in DCM to afford **57** (4 mg, 28.96%) as an off white gummy solid. ¹H NMR (400 MHz, DMSO-d₆) δ = 10.50 (s, 1H), 7.63 (s, 2H), 7.54 (s, 2H), 4.37 (t, *J* = 5.2 Hz, 1H), 4.17 (s, 3H), 3.82–3.79 (m, 1H), 2.50 (s, 6H), 1.65–1.50 (m, 5H), 1.45–1.30 (m, 4H), 0.90–0.75 (m, 3H) ppm. LCMS: 99.5% purity; *m/z* 489.2 [M+H]⁺, R_T_ 1.92 min. HPLC: 99.4% purity; R_T_ 5.34 min (BAKERBOND 1.8 µm C18 100 mm × 2.1 mm; Mobile Phase A: 0.05% FA in Water; Mobile Phase B: 0.05% FA in Acetonitrile; Flow Rate: 0.5 mL/min). Chiral HPLC: 100.0% purity; R_T_ 5.13 min (CHIRALPAK IK 250 × 4.6 mm 5 µm; Mobile Phase A: n-Hexane; Mobile Phase B: EtOH:MeOH (1:1); A/B: 20:80; Flow rate: 1 mL/min).

### Synthesis of (*S*)-*N*-(3-fluoro-4-((2-(2-hydroxyethyl)piperidin-1-yl)sulfonyl)phenyl)-1-methyl-3-(trifluoromethyl)-1*H*-pyrazole-5-carboxamide (58)

#### Step 1: Synthesis of (S)-2-(1-((2-fluoro-4-nitrophenyl)sulfonyl)piperidin-2-yl)ethan-1-ol

##### 142

To a stirred solution of (S)-2-(piperidin-2-yl)ethan-1-ol (250 mg, 1.93 mmol) and 2-fluoro-4-nitro-benzenesulfonyl chloride (0.46 g, 1.93 mmol) in DCM (4 mL) was added Et_3_N (0.59 g, 5.805 mmol) at 0 °C and the reaction mixture was stirred at room temperature for 16 h. The reaction mixture was quenched with water (10 mL) and extracted with DCM (2x 10 mL). Combined organic layers were dried over Na_2_SO_4_, filtered, and concentrated under reduced pressure. The crude compound was purified by flash chromatography eluted with 70% EtOAc in Heptane. Pure fractions were collected and concentrated under reduced pressure to afford **142** (260 mg, 40.02%) as a yellow liquid. LCMS: *m/z* 333.2 [M+H]^+^.

#### Step 2: Synthesis of (S)-2-(1-((2-fluoro-4-nitrophenyl)sulfonyl)piperidin-2-yl)ethyl acetate

##### 143

To a stirred solution of **142** (260 mg, 0.78 mmol) in DCM (4 mL) were added Et_3_N (0.24 g, 2.34 mmol), acetic anhydride (0.082 mL, 0.86 mmol) and 4-Dimethylaminopyridine (9 mg, 0.078 mmol) at 0 °C and the reaction mixture was stirred at room temperature for 1 h. The reaction mixture was concentrated under reduced pressure and the obtained crude compound was purified by flash chromatography eluted with 30% EtOAc in heptane. Pure fractions were collected and concentrated under reduced pressure to afford **143** (260 mg, quant.) as a yellow liquid. LCMS: *m/z* 375.2 [M+H]^+^.

#### Step 3: Synthesis of (S)-2-(1-((4-amino-2-fluorophenyl)sulfonyl)piperidin-2-yl)ethyl acetate

##### 144

To a solution of **143** (260 mg, 0.69 mmol) in MeOH (5 mL) was added Pd/C (60 mg,) at room temperature and the reaction mixture was stirred under hydrogen atmosphere (10 psi) for 4 h. after completion, the reaction mixture was filtered through a celite pad. The filtrate was concentrated under reduced pressure to afford crude **144** (210 mg, 87.80%). The crude was directly used as such in the next step without further purification. LCMS: *m/z* 345.2 [M+H]^+^.

#### Step 4: Synthesis of (S)-2-(1-((2-fluoro-4-(1-methyl-3-(trifluoromethyl)-1H-pyrazole-5-carboxamido)phenyl)sulfonyl)piperidin-2-yl)ethyl acetate

##### 145

To a stirred solution of **82** (130 mg, 0.67 mmol) in pyridine (2 mL) was added POCl_3_ (460 mg, 3.04 mmol) at 0 °C and followed by **144** (210 mg, 0.60 mmol). The reaction mixture was stirred at room temperature under N_2_ atmosphere for 16 h. The reaction mixture was quenched with cold water and extracted with EtOAc. Combined organic layers was dried over Na_2_SO_4_, filtered, and concentrated under reduced pressure. Crude was purified by flash chromatography eluted with 60 to 80% EtOAc in Heptane to afford **145** (240 mg, 75.6%) as yellow liquid. LCMS: *m/z* 521.2 [M+H]^+^.

#### Step 5: Synthesis of (S)-N-(3-fluoro-4-((2-(2-hydroxyethyl)piperidin-1-yl)sulfonyl)phenyl)-1-methyl-3-(trifluoromethyl)-1H-pyrazole-5-carboxamide (58)

To a stirred solution of **145** (240 mg, 0.46 mmol) in MeOH (5 mL) was added K_2_CO_3_ (0.19 g, 1.38 mmol) at 0 °C. The reaction mixture was allowed to room temperature and stirred for 16 h. The reaction mixture was concentrated under reduced pressure and the obtained crude was purified by flash chromatography eluted with 80% to 100% EtOAc in Heptane to afford **58** (90 mg, 40.8%) as an off white solid. ¹H NMR (400 MHz, DMSO-d₆) δ = 10.85 (s, 1H), 7.93–7.80 (m, 2H), 7.66 (dd, *J* = 1.9, 8.7 Hz, 1H), 7.54 (s, 1H), 4.38 (t, *J* = 5.0 Hz, 1H), 4.17 (s, 3H), 4.05 (q, *J* = 6.3 Hz, 1H), 3.74–3.64 (m, 1H), 3.34 (d, *J* = 5.1 Hz, 2H), 3.06 (t, *J* = 12.8 Hz, 1H), 1.69 (q, *J* = 6.9 Hz, 2H), 1.58–1.42 (m, 4H), 1.40–1.28 (m, 1H), 1.18–1.05 (m, 1H) ppm. LCMS: 99.3% purity; *m/z* 479.1 [M+H]⁺, R_T_ 2.24 min. HPLC: 99.6% purity; R_T_ 5.19 min (Mobile Phase A: 0.05% FA in Water; Mobile Phase B: 0.05% FA in Acetonitrile; Flow Rate: 0.5 mL/min). Chiral HPLC: 100.0% purity; R_T_ 4.47 min (CHIRALPAK IK 250 × 4.6 mm 5 µm; Mobile Phase A: n-Hexane; Mobile Phase B: EtOH:MeOH (1:1); A/B: 20:80; Flow rate: 1 mL/min).

### Synthesis of (*S*)-*N*-(4-((2-(2-hydroxyethyl)piperidin-1-yl)sulfonyl)-3-methoxyphenyl)-1-methyl-3-(trifluoromethyl)-1*H*-pyrazole-5-carboxamide (59)

#### Step 1: Synthesis of (S)-2-(1-((2-methoxy-4-nitrophenyl)sulfonyl)piperidin-2-yl)ethan-1-ol

##### 146

To a stirred solution of (S)-2-(piperidin-2-yl)ethan-1-ol (300 mg, 2.32 mmol) and Et_3_N (0.70 g, 6.97 mmol) in DCM (5 mL) was added 2-methoxy-4-nitro-benzenesulfonyl chloride (580 mg, 2.32 mmol) at 0 °C. The reaction mixture was stirred at room temperature for 16 h. The reaction mixture was quenched with water (10 mL) and extracted with DCM (2x 10 mL). Combined organic layers were dried over Na_2_SO_4_, filtered, and concentrated under reduced pressure. The crude compound was purified flash chromatography eluted with 40% EtOAc in Heptane to afford **146** (380 mg, 47.52%) as a yellow colour liquid.

#### Step 2: Synthesis of (S)-2-(1-((2-methoxy-4-nitrophenyl)sulfonyl)piperidin-2-yl)ethyl acetate

##### 147

To a stirred solution of **146** (380 mg, 1.10 mmol) in DCM (5 mL) were added Et_3_N (0.47 mL, 3.31 mmol), acetic anhydride (0.11 mL, 1.21 mmol) and 4-Dimethylaminopyridine (0.01 g, 0.1103 mmol) at 0 °C. the reaction mixture was stirred at room temperature for 2 h. The reaction mixture was concentrated under reduced pressure and the obtained crude was purified by flash chromatography eluted with 30% EtOAc in Heptane to afford **147** (400 mg, 93.82%) as yellow liquid. LCMS: *m/z* 387.1 [M+H]^+^.

#### Step 3: Synthesis of (S)-2-(1-((4-amino-2-methoxyphenyl)sulfonyl)piperidin-2-yl)ethyl acetate

##### 148

To a stirred solution of **147** (380 mg, 0.98 mmol) in EtOH (2 mL) was added Pd/C (80 mg) at room temperature and stirred under hydrogen atmosphere (10 psi) for 4 h. The reaction mixture was filtered through celite pad washed with EtOAc and concentrated under reduced pressure to afford crude **148** (350 mg, 99.86%) as yellow liquid. The crude compound was used as such in the next step without further purification. LCMS: *m/z* 357.2 [M+H]^+^.

#### Step 4: Synthesis of (S)-2-(1-((2-methoxy-4-(1-methyl-3-(trifluoromethyl)-1H-pyrazole-5-carboxamido)phenyl)sulfonyl)piperidin-2-yl)ethyl acetate

##### 149

To a stirred solution of **82** (89 mg, 0.46 mmol) in pyridine (1.5 mL) was added POCl_3_ (0.19 mL, 2.10 mmol) at 0 °C and followed by **148** (150 mg, 0.42 mmol). The reaction mixture was allowed to room temperature and stirred for 16 h. The reaction mixture was quenched with ice cold water and extracted with Ethyl acetate. Combined organic layers were dried over Na_2_SO_4_, filtered, and concentrated under reduced pressure. The obtained crude was purified by flash chromatography eluted with 60-80% EtOAc in Heptane to afford **149** (170 mg, 75.85%) as yellow syrup. LCMS: *m/z* 533.3 [M+H]^+^.

#### Step 5: Synthesis of (S)-N-(4-((2-(2-hydroxyethyl)piperidin-1-yl)sulfonyl)-3-methoxyphenyl)-1-methyl-3-(trifluoromethyl)-1H-pyrazole-5-carboxamide (59)

To a stirred solution of **149** (170 mg, 0.32 mmol) in MeOH (4 mL) was added K_2_CO_3_ (0.13 g, 0.95 mmol) at 0 °C. The reaction mixture was allowed to room temperature and stirred for 16 h. The reaction mixture was concentrated under reduced pressure. The crude compound was purified by flash chromatography eluted with 60% EtOAc in Heptane to afford **59** (87 mg, 56.5%) as an off white solid. ¹H NMR (400 MHz, DMSO-d₆) δ = 10.73 (s, 1H), 7.76 (d, *J* = 8.7 Hz, 1H), 7.66 (d, *J* = 1.7 Hz, 1H), 7.55 (s, 1H), 7.46 (dd, *J* = 1.8, 8.7 Hz, 1H), 4.34 (t, *J* = 5.1 Hz, 1H), 4.18 (s, 3H), 4.01–3.94 (m, 1H), 3.89 (s, 3H), 3.69–3.61 (m, 1H), 3.31–3.27 (m, 2H), 3.04–2.95 (m, 1H), 1.65 (q, *J* = 7.1 Hz, 2H), 1.55–1.41 (m, 4H), 1.40–1.29 (m, 1H), 1.18–1.04 (m, 1H) ppm. LCMS: 99.8% purity; *m/z* 491.26 [M+H]⁺, R_T_ 1.74 min. HPLC: 99.2% purity; R_T_ 5.05 min (BAKERBOND 1.8 µm C18 100 mm × 2.1 mm; Mobile Phase A: 0.05% FA in Water; Mobile Phase B: 0.05% FA in Acetonitrile; Flow Rate: 0.5 mL/min). Chiral HPLC: 100.0% purity; R_T_ 4.49 min (CHIRALPAK IK 250 × 4.6 mm 5 µm; Mobile Phase A: n-Hexane; Mobile Phase B: EtOH:MeOH (1:1); A/B: 20:80; Flow rate: 1 mL/min).

### Synthesis of (*S*)-*N*-(4-((2-(2-hydroxyethyl)piperidin-1-yl)sulfonyl)-3-methylphenyl)-1-methyl-3-(trifluoromethyl)-1*H*-pyrazole-5-carboxamide (60)

#### Step 1: Synthesis of (S)-2-(1-((2-methyl-4-nitrophenyl)sulfonyl)piperidin-2-yl)ethan-1-ol

##### 150

To a solution of (S)-2-(piperidin-2-yl)ethan-1-ol (300 mg, 2.32 mmol) in DCM (5 mL) were added Et_3_N (0.69 mL, 4.92 mmol) and 2-methyl-4-nitro-benzenesulfonyl chloride (500 mg, 2.12 mmol) at 0 °C and stirred at room temperature for 16 h. The reaction mixture was quenched with water (10 mL) and extracted with DCM (2x 10 mL). Combined organic layers were dried over Na_2_SO_4_, filtered, and concentrated under reduced pressure. The obtained crude compound was purified by flash chromatography eluted with 60 to 80% EtOAc in Heptane to afford **150** (400 mg, 57.40%) as a colorless liquid. LCMS: *m/z* 329.2 [M+H]^+^.

#### Step 2: Synthesis of (S)-2-(2-((tert-butyldimethylsilyl)oxy)ethyl)-1-((2-methyl-4-nitrophenyl)sulfonyl)piperidine

##### 151

To a solution of **150** 380 mg, 1.15 mmol) in DCM (10 mL) were added imidazole (250 mg, 3.67 mmol), tert-butyldimethylsilyl chloride (250 mg, 1.65 mmol) and DMAP (5 mg, 0.04 mmol) at 0 °C and allowed to stir at room temperature for 16 h. The reaction mixture was quenched with cool water (20 mL) and extracted with DCM (2x 20 mL). Combined organic layers were dried over Na_2_SO_4_, filtered, and concentrated under reduced pressure. The obtained crude was purified by flash chromatography eluted with 40% EtOAc in Heptane to afford **151** (400 mg, 78%) as a colorless liquid. LCMS: *m/z* 443.2 [M+H]^+^.

#### Step 3: Synthesis of (S)-4-((2-(2-((tert-butyldimethylsilyl)oxy)ethyl)piperidin-1-yl)sulfonyl)-3-methylaniline

##### 152

To a stirred solution of **151** (200 mg, 0.61 mmol) in EtOAc (10 mL) was added Pd/C (200 mg) at room temperature and the reaction mixture was stirred under hydrogen atmosphere (ballon pressure) for 16 h. The reaction mixture was filtered through a celite pad and the resulting filtrate was concentrated under reduced pressure to afford **152** (180 mg, 71.6%) as a colorless liquid. LCMS: *m/z* 413.4 [M+H]^+^.

#### Step 4: Synthesis of (S)-N-(4-((2-(2-((tert-butyldimethylsilyl)oxy)ethyl)piperidin-1-yl)sulfonyl)-3- methylphenyl)-1-methyl-3-(trifluoromethyl)-1H-pyrazole-5-carboxamide

##### 153

To a stirred solution of **152** (80 mg, 0.19 mmol) and **110** (50 mg, 0.235 mmol) in DCM (10 mL) was added Et_3_N (0.2 mL) at 0 °C and stirred at room temperature for 16 h. Progress of the reaction was monitor by TLC. After completion, the reaction mixture was concentrated under reduced pressure. The obtained crude was purified by flash chromatography eluted with 40% EtOAc in Heptane to afford **153** (55 mg, 48.19%) as an off white solid. LCMS: *m/z* 589.2 [M+H]^+^.

#### Step 5: Synthesis of (S)-N-(4-((2-(2-hydroxyethyl)piperidin-1-yl)sulfonyl)-3-methylphenyl)-1- methyl-3-(trifluoromethyl)-1H-pyrazole-5-carboxamide (60)

To a stirred solution of **153** (55 mg, 0.11 mmol) in THF (5 mL) was added TBAF (1M in THF, 0.3 mL) at 0 °C and stirred at room temperature for 16 h. The reaction mixture was concentrated under reduced pressure. The obtained crude was purified by flash chromatography eluted with EtOAc to afford **60** (25 mg, 45%) as an off white solid. ¹H NMR (400 MHz, DMSO-d₆) δ = 10.63 (s, 1H), 7.88 (d, *J* = 8.6 Hz, 1H), 7.81–7.72 (m, 2H), 7.54 (s, 1H), 4.38 (t, *J* = 5.1 Hz, 1H), 4.17 (s, 3H), 3.97– 3.88 (m, 1H), 3.48 (dd, *J* = 3.0, 13.5 Hz, 1H), 3.30–3.22 (m, 2H), 3.05–2.96 (m, 1H), 2.52 (s, 3H), 1.81–1.64 (m, 2H), 1.62–1.43 (m, 5H), 1.29–1.14 (m, 1H) ppm. LCMS: 97.8% purity; *m/z* 475.1 [M+H]⁺, R_T_ 1.87 min. HPLC: 96.4% purity; R_T_ 5.20 min (BAKERBOND 1.8 µm C18 100 mm × 2.1 mm; Mobile Phase A: 0.05% FA in Water; Mobile Phase B: 0.05% FA in Acetonitrile; Flow Rate: 0.5 mL/min). Chiral HPLC: 96.9% purity; R_T_ 4.47 min (CHIRALPAK IK 250 × 4.6 mm 5 µm; Mobile Phase A: n-Hexane; Mobile Phase B: EtOH:MeOH (1:1); A/B: 20:80; Flow rate: 1 mL/min).

### Synthesis of (*S*)-*N*-(4-((2-(2-hydroxyethyl)piperidin-1-yl)sulfonyl)-2-methylphenyl)-1-methyl- 3-(trifluoromethyl)-1*H*-pyrazole-5-carboxamide (61)

#### Step 1: Synthesis of (S)-2-(1-((3-methyl-4-nitrophenyl)sulfonyl)piperidin-2-yl)ethan-1-ol

##### 154

To a stirred solution of (S)-2-(piperidin-2-yl)ethan-1-ol (500 mg, 3.87 mmol) in DCM (5 mL) were added Et_3_N (1.1 mL, 7.74 mmol) and 3-methyl-4-nitro-benzenesulfonyl chloride (0.91 g, 3.87 mmol) at 0 °C and stirred at room temperature for 16 h. The reaction mixture was quenched with water (10 mL) and extracted with DCM (2x 10 mL). Combined organic layers were dried over Na_2_SO_4_, filtered, and concentrated under reduced pressure. The obtained crude compound was purified by flash chromatography eluted with 60% to 80% EtOAc in Heptane to afford **154** (610 mg, 48%) as a white solid. LCMS: *m/z* 329.1 [M+H]^+^.

#### Step 2: Synthesis of (S)-2-(2-((tert-butyldimethylsilyl)oxy)ethyl)-1-((3-methyl-4- nitrophenyl)sulfonyl)piperidine

##### 155

To a stirred solution of **154** (600 mg, 1.82 mmol) in DCM (10 mL) were added imidazole (377 mg, 5.48 mmol), tert-butyldimethylsilyl chloride (410 mg, 2.74 mmol) and DMAP (22 mg, 0.18 mmol) at 0 °C and allowed to stir at room temperature for 16 h. The reaction mixture was quenched with cool water (20 mL) and extracted with DCM (2x 20 mL). Combined organic layers were dried over Na_2_SO_4_, filtered, and concentrated under reduced pressure. Crude compound was purified by flash chromatography eluted with 40% EtOAc in Heptane to afford **155** (690 mg, 85.3%) as a colorless liquid. LCMS: *m/z* 443.2 [M+H]^+^.

#### Step 3: Synthesis of (S)-4-((2-(2-((tert-butyldimethylsilyl)oxy)ethyl)piperidin-1-yl)sulfonyl)-2-methylaniline

##### 156

To a stirred solution of **155** (600 mg, 1.35 mmol) in MeOH (10 mL) was added Pd/C (500 mg) at room temperature. The reaction mixture was stirred in an autoclave under hydrogen pressure (50 psi) for 4 h. The reaction mixture was filtered through a celite pad and the resulting filtrate was concentrated under reduced pressure afforded **156** (150 mg, 26.81%). LCMS: *m/z* 413.2 [M+H]^+^.

#### Step 4: Synthesis of (S)-N-(4-((2-(2-((tert-butyldimethylsilyl)oxy)ethyl)piperidin-1-yl)sulfonyl)-2-methylphenyl)-1-methyl-3-(trifluoromethyl)-1H-pyrazole-5-carboxamide

##### 157

To a stirred solution of **156** (50 mg, 0.12 mmol) and **110** (50 mg, 0.235 mmol) in DCM (10 mL) was added Et_3_N (0.3 mL, 2 mmol) at 0 °C and stirred at room temperature for 16 h. The reaction mixture was concentrated under reduced pressure. The obtained crude was purified by flash chromatography to afford **157** (45 mg, 63%) as colorless gummy liquid. LCMS: *m/z* 589.4 [M+H]^+^.

#### Step 5: Synthesis of (S)-N-(4-((2-(2-hydroxyethyl)piperidin-1-yl)sulfonyl)-2-methylphenyl)-1-methyl-3-(trifluoromethyl)-1H-pyrazole-5-carboxamide (61)

To a stirred solution of **157** (25 mg, 0.05 mmol) in THF (3 mL) was added TBAF (1M in THF, 1 mL) at 0 °C and stirred at room temperature for 16 h. The reaction mixture was concentrated under reduced pressure. The obtained crude was purified by flash chromatography eluted with EtOAc to afford **61** (7 mg, 28%) as an off white solid. ¹H NMR (400 MHz, DMSO-d₆) δ = 10.18 (s, 1H), 7.78–7.73 (m, 1H), 7.71–7.67 (m, 1H), 7.65–7.61 (m, 1H), 7.53 (s, 1H), 4.41 (t, *J* = 5.0 Hz, 1H), 4.17 (s, 3H), 4.14–4.07 (m, 1H), 3.72–3.64 (m, 1H), 3.38 (q, *J* = 5.6 Hz, 2H), 3.02–2.96 (m, 1H), 2.34 (s, 3H), 1.70–1.60 (m, 2H), 1.31–1.21 (m, 4H), 1.13–1.03 (m, 1H), 0.91–0.82 (m, 1H) ppm. LCMS: 96.1% purity; *m/z* 475.1 [M+H]⁺, R_T_ 4.19 min. HPLC: 96.8% purity; R_T_ 5.02 min (BAKERBOND 1.8 µm C18 100 mm × 2.1 mm; Mobile Phase A: 0.05% TFA in Water; Mobile Phase B: 0.05% TFA in Acetonitrile; Flow Rate: 0.5 mL/min). Chiral HPLC: 98.1% purity; R_T_ 4.61 min (CHIRALPAK IK 250 × 4.6 mm 5 µm; Mobile Phase A: n-Hexane; Mobile Phase B: EtOH:MeOH (1:1); A/B: 20:80; Flow Rate: 1 mL/min).

### Synthesis of (*S*)-*N*-(4-((2-(2-hydroxyethyl)piperidin-1-yl)sulfonyl)-2-methoxyphenyl)-1-methyl-3-(trifluoromethyl)-1*H*-pyrazole-5-carboxamide (62)

#### Step 1: Synthesis of (S)-2-(1-((3-methoxy-4-nitrophenyl)sulfonyl)piperidin-2-yl)ethan-1-ol

##### 158

To a stirred solution of (S)-2-(piperidin-2-yl)ethan-1-ol (300 mg, 2.32 mmol) and 3-methoxy-4-nitro-benzenesulfonyl chloride (580 mg, 2.32 mmol) in DCM (5 mL) was added Et_3_N (0.98 mL, 6.96 mmol) at 0 °C and stirred at room temperature for 16 h. The reaction mixture was quenched with water (10 mL) and extracted with DCM (2x 10 mL). Combined organic layers were dried over Na_2_SO_4_, filtered, and concentrated under reduced pressure. The crude compound was purified by flash chromatography eluted with 60% of EtOAc in Heptane to afford **158** (350 mg, 43.7%) as a white solid. LCMS: *m/z* 345.2 [M+H]^+^.

#### Step 2: Synthesis of (S)-2-(1-((3-methoxy-4-nitrophenyl)sulfonyl)piperidin-2-yl)ethyl acetate

##### 159

To a stirred solution of **158** (350 mg, 1.01 mmol) in DCM (5 mL) were added Et_3_N (0.43 mL, 3.05 mmol), acetic anhydride (0.1 mL, 1.12 mmol) and DMAP (0.01 g, 0.10 mmol) at 0° C. Reaction mixture was stirred at room temperature for 1 h. The reaction mixture was concentrated under reduced pressure. The crude compound was purified by flash chromatography eluted with 30% EtOAc in Heptane to afford **159** (360 mg, 91.6%) as a yellow liquid. LCMS: *m/z* 387.2 [M+H]^+^.

#### Step 3: Synthesis of (S)-2-(1-((4-amino-3-methoxyphenyl)sulfonyl)piperidin-2-yl)ethyl acetate

##### 160

To a stirred solution of **159** (360 mg, 0.93 mmol) in MeOH (5 mL) in a autoclave was added Pd/C (70 mg) at room temperature. The reaction mixture was stirred under hydrogen atmosphere for 4 h. The reaction mixture was filtered through a celite pad. The filtrate was concentrated under reduced pressure to obtain **160** (310 mg, 93.3%). LCMS: *m/z* 357.2 [M+H]^+^.

#### Step 4: Synthesis of (S)-2-(1-((3-methoxy-4-(1-methyl-3-(trifluoromethyl)-1H-pyrazole-5-carboxamido)phenyl)sulfonyl)piperidin-2-yl)ethyl acetate

##### 161

To a stirred solution of **82** (89 mg, 0.46 mmol) in pyridine (1.5 mL) was added POCl_3_ (0.19 mL, 2.10 mmol) at 0 °C and followed by **160** (150 mg, 0.42 mmol). The reaction mixture was then slowly allowed to room temperature and stirred for 16 h. The reaction mixture quenched with cold water and extracted with Ethyl acetate (twice). Combined organic layers were dried over Na_2_SO_4_, filtered, and concentrated under reduced pressure. The crude compound was purified by flash chromatography to afford **161**(160 mg, 71.3%). LCMS: *m/z* 533.3 [M+H]^+^.

#### Step 5: Synthesis of (S)-N-(4-((2-(2-hydroxyethyl)piperidin-1-yl)sulfonyl)-2-methoxyphenyl)-1-methyl-3-(trifluoromethyl)-1H-pyrazole-5-carboxamide (62)

To a stirred solution of **161** (120 mg, 0.22 mmol) in MeOH (2 mL) was added K_2_CO_3_ (90 mg, 0.67 mmol) at room temperature and stirred for 2 h. Progress of the reaction was monitored by TLC and LCMS. After completion of the reaction crude was purified by flash chromatography eluted with 60% to 100% EtOAc in Heptane to afford **62** (61 mg, 55.1%) as an off white solid. ¹H NMR (400 MHz, DMSO-d₆) δ = 9.91 (s, 1H), 7.97 (d, *J* = 8.3 Hz, 1H), 7.59 (s, 1H), 7.48–7.41 (m, 2H), 4.45 (t, *J* = 5.0 Hz, 1H), 4.16 (s, 3H), 4.15–4.13 (m, 1H), 3.93 (s, 3H), 3.74–3.67 (m, 1H), 3.41–3.35 (m, 2H), 2.98 (t, *J* = 12.5 Hz, 1H), 1.71–1.58 (m, 2H), 1.52–1.37 (m, 4H), 1.34–1.23 (m, 1H), 1.16–1.04 (m, 1H) ppm. LCMS: 98.0% purity; *m/z* 491.2 [M+H]⁺, R_T_ 1.81 min. HPLC: 96.7% purity; R_T_ 5.30 min (BAKERBOND 1.8 µm C18 100 mm × 2.1 mm; Mobile Phase A: 0.05% FA in Water; Mobile Phase B: 0.05% FA in Acetonitrile; Flow Rate: 0.5 mL/min). Chiral HPLC: 98.2% purity; R_T_ 5.75 min (CHIRALPAK IA 250 × 4.6 mm 5 µm; Mobile Phase A: n-Hexane; Mobile Phase B: EtOH:MeOH (1:1); A/B: 20:80; Flow Rate: 1 mL/min).

### Synthesis of (*S*)-*N*-(4-((2-(2-hydroxyethyl)piperidin-1-yl)sulfonyl)phenyl)-1-methyl-4-(trifluoromethyl)-1*H*-pyrazole-5-carboxamide (63)

#### Step 1: Synthesis of (S)-2-(1-((4-(1-methyl-4-(trifluoromethyl)-1H-pyrazole-5-carboxamido)phenyl)sulfonyl)piperidin-2-yl)ethyl acetate

##### 162

To a stirred solution of **124** (100 mg, 0.30 mmol) in pyridine (1.5 mL) were added 1-methyl-4-(trifluoromethyl)-1*H*-pyrazole-5-carboxylic acid (42 mg, 0.36 mmol) and phosphoryl chloride (0.5 mL, 5 mmol) at 0 °C and stirred the reaction mixture at room temperature for 2 h. The reaction mixture was quenched with cool water (10 mL) and extracted with ethyl acetate (2 x 10 mL). Combined organic layers were dried over Na_2_SO_4_, filtered, and concentrated under reduced pressure. The obtained crude was further purified by flash chromatography eluted with 40% EtOAc in Heptane to afford **162** (20 mg, 12.21%). LCMS: *m/z* 503.1 [M+H]^+^.

#### Step 2: Synthesis of (S)-N-(4-((2-(2-hydroxyethyl)piperidin-1-yl)sulfonyl)phenyl)-1-methyl-4-(trifluoromethyl)-1H-pyrazole-5-carboxamide (63)

To a solution of **162** (20 mg, 0.04 mmol) in MeOH (5 mL) was added K_2_CO_3_ (10 mg, 0.08 mmol) and the reaction mixture was stirred at room temperature for 3 h. The reaction mixture was concentrated under reduced pressure and the crude was diluted with water (10 mL) and extracted with EtOAc (2 x 10 mL). Combined organic layers were dried over Na_2_SO_4_, filtered, and concentrated under reduced pressure. The crude compound was purified by flash chromatography eluted with 90% EtOAc in Heptane. Pure fractions were collected and concentrated under reduced pressure to afford **63** (5.7 mg, 30%) as a white solid. ¹H NMR (400 MHz, DMSO-d₆) δ = 10.31–10.18 (m, 1H), 8.02 (s, 1H), 7.89–7.81 (m, 4H), 4.40 (t, *J* = 5.1 Hz, 1H), 4.13–4.05 (m, 1H), 3.95 (s, 3H), 3.65 (dd, *J* = 3.4, 13.4 Hz, 1H), 3.41–3.34 (m, 2H), 3.03–2.93 (m, 1H), 1.73–1.58 (m, 2H), 1.51–1.37 (m, 4H), 1.32–1.21 (m, 1H), 1.16–1.05 (m, 1H) ppm. LCMS: 96.2% purity; *m/z* 461.0 [M+H]⁺, R_T_ 2.14 min. HPLC: 96.4% purity; R_T_ 4.67 min (BAKERBOND 1.8 µm C18 100 mm × 2.1 mm; Mobile Phase A: 0.05% FA in Water; Mobile Phase B: 0.05% FA in Acetonitrile; Flow Rate: 0.5 mL/min). Chiral HPLC: 96.5% purity; R_T_ 5.37 min (CHIRALPAK IK 250 × 4.6 mm 5 µm; Mobile Phase A: n-Hexane; Mobile Phase B: EtOH:MeOH (1:1); A/B: 50:50; Flow rate: 1 mL/min).

### Synthesis of (*S*)-*N*-(4-((2-(2-hydroxyethyl)piperidin-1-yl)sulfonyl)phenyl)cyclopropanecarboxamide (64)

#### Step 1: Synthesis of (S)-2-(1-((4-(cyclopropanecarboxamido)phenyl)sulfonyl)piperidin-2-yl)ethyl acetate

##### 163

To a stirred solution of **124** (100 mg, 0.30 mmol) in DCM (5 mL) was added Et_3_N (0.08 mL, 0.61 mmol) and cyclopropanecarbonyl chloride (40 mg, 0.36 mmol) at 0 °C and the reaction mixture was stirred at room temperature for 16 h. The reaction mixture was quenched with water (10 mL) and extracted with DCM (2 x 20 mL). Combined organic layers were dried over Na_2_SO_4_, filtered, and concentrated under reduced pressure. The crude compound was purified by flash chromatography to afford **163** (70 mg, 33.6%) as yellow liquid. LCMS: *m/z* 395.0 [M+H]^+^.

#### Step 2: Synthesis of (S)-N-(4-((2-(2-hydroxyethyl)piperidin-1-yl)sulfonyl)phenyl)cyclopropanecarboxamide (64)

To a stirred solution of **163** (80 mg, 0.20 mmol) in MeOH (3 mL) was added K_2_CO_3_ (50 mg, 0.40 mmol) at room temperature and stirred for 3 h. The progress of the reaction was monitored by the TLC. After completion, the reaction mixture was concentrated under reduced pressure and the crude was diluted with water (5 mL) and extracted with EtOAc (2x 10 mL). Combined organic layers were dried over Na_2_SO_4_, filtered, and concentrated under reduced pressure. The obtained crude compound was further purified by flash chromatography, eluted with 80% EtOAc in Heptane. Pure fractions were collected and concentrated under reduced pressure to afford as **64** (45 mg, 60.4%) as a colourless liquid. ¹H NMR (400 MHz, DMSO-d₆) δ = 10.57 (s, 1H), 7.81–7.69 (m, 4H), 4.40–4.34 (m, 1H), 4.09–4.00 (m, 1H), 3.68–3.59 (m, 1H), 3.35 (q, *J* = 5.6 Hz, 2H), 3.00–2.90 (m, 1H), 1.85–1.77 (m, 1H), 1.70–1.55 (m, 2H), 1.49–1.35 (m, 4H), 1.30–1.17 (m, 1H), 1.12–1.00 (m, 1H), 0.83 (d, *J* = 6.1 Hz, 4H) ppm. LCMS: 96.7% purity; *m/z* 353.1 [M+H]⁺, R_T_ 2.13 min.

HPLC: 98.8% purity; R_T_ 4.22 min (BAKERBOND 1.8 µm C18 100 mm × 2.1 mm; Mobile Phase A: 0.05% TFA in Water; Mobile Phase B: 0.05% TFA in Acetonitrile; Flow Rate: 0.5 mL/min). Chiral HPLC: 99.2% purity; R_T_ 5.75 min (CHIRALPAK IK 250 × 4.6 mm 5 µm; Mobile Phase A: n-Hexane; Mobile Phase B: EtOH:MeOH (1:1); A/B: 50:50; Flow rate: 1 mL/min).

### Synthesis of (*S*)-*N*-(4-((2-(2-hydroxyethyl)piperidin-1-yl)sulfonyl)phenyl)acetamide (65)

To a stirred solution of 2-[(2S)-2-piperidyl]ethanol (70 mg, 0.54 mmol) in DCM (5 mL) was added Et_3_N (0.14 mL, 0.98 mmol) at 0 °C and stirred for 5 min. 4-acetamidobenzenesulfonyl chloride (100 mg, 0.42 mmol) was added to the reaction mixture at 0 °C and stirred at room temperature for 16 h. The reaction mixture was concentrated under reduced pressure and the obtained crude was purified by flash chromatography eluted with 40 to 60% EtOAc in Heptane to afford **65** (45 mg, 32.22%) as colourless gummy solid. ¹H NMR (400 MHz, DMSO-d₆) δ = 10.30 (s, 1H), 7.79–7.70 (m, 4H), 4.37 (t, *J* = 5.1 Hz, 1H), 4.08–4.00 (m, 1H), 3.67–3.59 (m, 1H), 3.39–3.33 (m, 2H), 3.01–2.91 (m, 1H), 2.08 (s, 3H), 1.70–1.55 (m, 2H), 1.49–1.34 (m, 4H), 1.29–1.17 (m, 1H), 1.11–0.98 (m, 1H) ppm. LCMS: 99.0% purity; *m/z* 327.2 [M+H]⁺, R_T_ 1.97 min. HPLC: 98.7% purity; R_T_ 3.76 min (BAKERBOND 1.8 µm C18 100 mm × 2.1 mm; Mobile Phase A: 0.05% FA in Water; Mobile Phase B: 0.05% FA in Acetonitrile; Flow Rate: 0.5 mL/min).

### Synthesis of (*S*)-*N*-(4-((2-(2-hydroxyethyl)piperidin-1-yl)sulfonyl)phenyl)-3-(trifluoromethyl)-1*H*-pyrazole-5-carboxamide (66)

Synthesised using the two-step procedure described for **63** using 3-(trifluoromethyl)-1*H*-pyrazole-5-carboxylic acid. Afforded **66** (19 mg) as a white solid. ¹H NMR (400 MHz, DMSO-d₆) δ = 14.71 (br s, 1H), 10.64 (br s, 1H), 7.96 (d, *J* = 8.8 Hz, 2H), 7.83 (d, *J* = 8.8 Hz, 2H), 7.53 (s, 1H), 4.39 (t, *J* = 5.1 Hz, 1H), 4.13–4.03 (m, 1H), 3.70–3.62 (m, 1H), 3.40–3.34 (m, 2H), 2.98 (t, *J* = 12.6 Hz, 1H), 1.73–1.58 (m, 2H), 1.50–1.37 (m, 4H), 1.31–1.21 (m, 1H), 1.14–1.02 (m, 1H) ppm. LCMS: 99.4% purity; *m/z* 447.2 [M+H]⁺, R_T_ 1.64 min. HPLC: 99.1% purity; R_T_ 4.66 min (BAKERBOND 1.8 µm C18 100 mm × 2.1 mm; Mobile Phase A: 0.05% TFA in Water; Mobile Phase B: 0.05% TFA in Acetonitrile; Flow Rate: 0.5 mL/min). Chiral HPLC: 100.0% purity; R_T_ 4.16 min (CHIRALPAK IK 250 × 4.6 mm 5 µm; Mobile Phase A: n-Hexane; Mobile Phase B: EtOH:MeOH (1:1); A/B: 20:80; Flow rate: 1 mL/min).

### Synthesis of (*S*)-*N*-(4-((2-(2-hydroxyethyl)piperidin-1-yl)sulfonyl)phenyl)-1*H*-pyrazole-3-carboxamide (67)

Synthesised using the two-step procedure described for **63** using 1*H*-pyrazole-3-carboxylic acid. Afforded **67** (18 mg) as a white solid. ¹H NMR (400 MHz, DMSO-d₆) δ = 13.55–13.45 (m, 1H), 10.52–10.38 (m, 1H), 8.04 (d, *J* = 8.8 Hz, 2H), 7.94–7.86 (m, 1H), 7.81–7.73 (m, 2H), 6.83 (br s, 1H), 4.43–4.34 (m, 1H), 4.11–4.04 (m, 1H), 3.70–3.61 (m, 1H), 3.41–3.30 (m, 2H), 3.02–2.92 (m, 1H), 1.74–1.57 (m, 2H), 1.50–1.36 (m, 4H), 1.32–1.20 (m, 1H), 1.16–1.01 (m, 1H) ppm. LCMS: 99.5% purity; *m/z* 379.0 [M+H]⁺, R_T_ 2.80 min. HPLC: 98.5% purity; R_T_ 4.82 min (XSelect CSH C18 2.5 µm 100 mm × 3 mm; Mobile Phase A: 0.05% TFA in Water; Mobile Phase B: 0.05% TFA in Acetonitrile; Flow Rate: 0.5 mL/min). Chiral HPLC: 98.4% purity; R_T_ 10.02 min (CHIRALPAK IG 250 × 4.6 mm 5 µm; Mobile Phase A: n-Hexane; Mobile Phase B: EtOH:MeOH (1:1); A/B: 20:80; Flow Rate: 1 mL/min).

### Synthesis of (*S*)-*N*-(4-((2-(2-hydroxyethyl)piperidin-1-yl)sulfonyl)phenyl)-3-(trifluoromethyl)isoxazole-5-carboxamide (68)

Synthesised using the two-step procedure described for **63** using 3-(trifluoromethyl)isoxazole-5-carboxylic acid. Afforded **68** (34 mg) as a white solid. ¹H NMR (400 MHz, DMSO-d₆) δ = 11.26 (br s, 1H), 7.98 (d, *J* = 8.8 Hz, 2H), 7.92 (s, 1H), 7.85 (d, *J* = 8.8 Hz, 2H), 4.43–4.36 (m, 1H), 4.13–4.04 (m, 1H), 3.71–3.62 (m, 1H), 3.40–3.33 (m, 2H), 2.99 (t, *J* = 12.9 Hz, 1H), 1.73–1.58 (m, 2H), 1.50–1.36 (m, 4H), 1.31–1.19 (m, 1H), 1.15–1.00 (m, 1H) ppm. LCMS: 99.8% purity; *m/z* 448.1 [M+H]⁺, R_T_ 2.15 min. HPLC: 99.6% purity; R_T_ 5.05 min (BAKERBOND 1.8 µm C18 100 mm × 2.1 mm; Mobile Phase A: 0.05% FA in Water; Mobile Phase B: 0.05% FA in Acetonitrile; Column Temperature: 50 °C; Flow Rate: 0.5 mL/min; ACN:Water 80:20). Chiral HPLC: 100.0% purity; R_T_ 5.45 min (CHIRALPAK IH 250 × 4.6 mm 5 µm; Mobile Phase A: n-Hexane; Mobile Phase B: EtOH:MeOH (1:1); A/B: 50:50; Flow rate: 1 mL/min).

### Synthesis of (*S*)-*N*-(4-((2-(2-hydroxyethyl)piperidin-1-yl)sulfonyl)phenyl)-4-(trifluoromethyl)benzamide (69)

Synthesised using the two-step procedure described for **63** using 4-(trifluoromethyl)benzoic acid. Afforded **69** (23 mg) as a white solid. ¹H NMR (400 MHz, DMSO-d₆) δ = 10.81 (s, 1H), 8.16 (d, *J* = 8.1 Hz, 2H), 8.00 (d, *J* = 8.7 Hz, 2H), 7.96–7.90 (m, 2H), 7.82 (d, *J* = 8.7 Hz, 2H), 4.41 (t, *J* = 5.0 Hz, 1H), 4.08 (q, *J* = 6.2 Hz, 1H), 3.71–3.62 (m, 1H), 3.40–3.34 (m, 2H), 3.03–2.93 (m, 1H), 1.74–1.56 (m, 2H), 1.51–1.37 (m, 4H), 1.32–1.18 (m, 1H), 1.14–1.01 (m, 1H) ppm. LCMS: 99.7% purity; *m/z* 457.3 [M+H]⁺, R_T_ 1.82 min. HPLC: 99.3% purity; R_T_ 5.26 min (BAKERBOND 1.8 µm C18 100 mm × 2.1 mm; Mobile Phase A: 0.05% FA in Water; Mobile Phase B: 0.05% FA in Acetonitrile; Flow rate: 0.5 mL/min). Chiral HPLC: 98.5% purity; R_T_ 6.06 min (CHIRALPAK IG 250 × 4.6 mm 5 µm; Mobile Phase A: n-Hexane; Mobile Phase B: EtOH:MeOH (1:1); A/B: 20:80; Flow rate: 1 mL/min).

### Synthesis of (*S*)-*N*-(4-((2-(2-hydroxyethyl)piperidin-1-yl)sulfonyl)phenyl)-2-(trifluoromethyl)benzamide (70)

Synthesised using the two-step procedure described for **63** using 2-(trifluoromethyl)benzoic acid. Afforded **70** (28 mg) as a white solid. ¹H NMR (400 MHz, DMSO-d₆) δ = 10.97 (s, 1H), 7.90–7.72 (m, 8H), 4.43 (t, *J* = 4.8 Hz, 1H), 4.08 (d, *J* = 6.0 Hz, 1H), 3.65 (d, *J* = 11.2 Hz, 1H), 3.38–3.37 (m, 2H), 2.97 (t, *J* = 12.8 Hz, 1H), 1.71–1.59 (m, 2H), 1.48–1.42 (m, 4H), 1.29–1.23 (m, 1H), 1.15–1.07 (m, 1H) ppm. LCMS: 99.4% purity; *m/z* 457.3 [M+H]⁺, R_T_ 1.69 min. HPLC: 99.2% purity; R_T_ 4.85 min (BAKERBOND 1.8 µm C18 100 mm × 2.1 mm; Mobile Phase A: 0.05% FA in Water; Mobile Phase B: 0.05% FA in Acetonitrile; Flow Rate: 0.5 mL/min). Chiral HPLC: 98.8% purity; R_T_ 5.18 min (CHIRALPAK IG 250 × 4.6 mm 5 µm; Mobile Phase A: n-Hexane; Mobile Phase B: EtOH:MeOH (1:1); A/B: 20:80; Flow rate: 1 mL/min).

### Synthesis of (*S*)-*N*-(4-((2-(2-hydroxyethyl)piperidin-1-yl)sulfonyl)phenyl)-3-(trifluoromethyl)benzamide (71)

Synthesised using the two-step procedure described for **63** using 3-(trifluoromethyl)benzoic acid. Afforded **71** (34 mg) as a white solid. ¹H NMR (400 MHz, DMSO-d₆) δ = 10.79 (s, 1H), 8.33–8.24 (m, 2H), 8.00 (d, *J* = 8.9 Hz, 3H), 7.86–7.78 (m, 3H), 4.39 (t, *J* = 5.1 Hz, 1H), 4.14–4.03 (m, 1H), 3.71–3.62 (m, 1H), 3.42–3.33 (m, 2H), 2.99 (t, *J* = 12.6 Hz, 1H), 1.75–1.56 (m, 2H), 1.50–1.36 (m, 4H), 1.32–1.20 (m, 1H), 1.16–1.01 (m, 1H) ppm. LCMS: 98.8% purity; *m/z* 457.1 [M+H]⁺, R_T_ 4.38 min. HPLC: 99.6% purity; R_T_ 5.27 min (BAKERBOND 1.8 µm C18 100 mm × 2.1 mm; Mobile Phase A: 0.05% FA in Water; Mobile Phase B: 0.05% FA in Acetonitrile; Flow Rate: 0.5 mL/min). Chiral HPLC: 98.4% purity; R_T_ 8.25 min (CHIRALPAK IA 250 × 4.6 mm 5 µm; Mobile Phase A: n-Hexane; Mobile Phase B: EtOH:MeOH (1:1); A/B: 50:50; Flow Rate: 1 mL/min).

### Synthesis of (*S*)-*N*-(4-((2-(2-hydroxyethyl)piperidin-1-yl)sulfonyl)phenyl)benzamide (72)

To a stirred solution of To a stirred solution of **124** (50 mg, 0.15 mmol) and benzoic acid (22 mg, 0.18 mmol) in pyridine (1.5 mL) was added phosphoryl chloride (0.5 mL) at 0 °C and the reaction mixture was stirred at RT for 3 h. The reaction mixture was quenched with 1N HCl (10 mL) and extracted with EtOAc (2 x 15 mL). Combined organic layers were dried over Na_2_SO_4_, filtered, and concentrated under reduced pressure. The obtained crude compound was purified by flash chromatography eluted with 90% EtOAc in Heptane. Pure fractions were collected and concentrated under reduced pressure to afford **72** (6 mg, 9.98%) as an off-white solid. ¹H NMR (400 MHz, DMSO-d₆) δ = 10.60 (s, 1H), 8.04–7.92 (m, 4H), 7.80 (d, *J* = 8.8 Hz, 2H), 7.65–7.59 (m, 1H), 7.59–7.52 (m, 2H), 4.40 (t, *J* = 5.1 Hz, 1H), 4.13–4.03 (m, 1H), 3.71–3.61 (m, 1H), 3.42–3.34 (m, 2H), 2.98 (t, *J* = 12.8 Hz, 1H), 1.74–1.55 (m, 2H), 1.51–1.35 (m, 4H), 1.33–1.18 (m, 1H), 1.15–1.01 (m, 1H) ppm. LCMS: 98.3% purity; *m/z* 387.3 [M–H]⁻, R_T_ 1.67 min. HPLC: 98.1% purity; R_T_ 4.67 min (BAKERBOND 1.8 µm C18 100 mm × 2.1 mm; Mobile Phase A: 0.05% FA in Water; Mobile Phase B: 0.05% FA in Acetonitrile; Flow Rate: 0.5 mL/min). Chiral HPLC: 98.0% purity; R_T_ 7.48 min (CHIRALPAK IH 250 × 4.6 mm 5 µm; Mobile Phase A: n-Hexane; Mobile Phase B: EtOH/MeOH (1:1); A/B: 70:30; Flow rate: 1 mL/min).

### Synthesis of (*S*)-*N*-(4-((2-(2-hydroxyethyl)piperidin-1-yl)sulfonyl)phenyl)-1-(trifluoromethyl)-1*H*-imidazole-4-carboxamide (73)

Synthesised using the two-step procedure described for **63** using 1-(trifluoromethyl)-1*H*-imidazole-4-carboxylic acid. Afforded **73** (31 mg) as a white solid. ¹H NMR (400 MHz, DMSO-d₆) δ = 10.55 (s, 1H), 8.68 (d, *J* = 1.3 Hz, 1H), 8.61 (d, *J* = 1.4 Hz, 1H), 8.06 (d, *J* = 8.8 Hz, 2H), 7.78 (d, *J* = 8.9 Hz, 2H), 4.39 (t, *J* = 5.1 Hz, 1H), 4.11–4.04 (m, 1H), 3.65 (dd, *J* = 2.4, 14.2 Hz, 1H), 3.40–3.33 (m, 2H), 2.97 (t, *J* = 12.5 Hz, 1H), 1.70–1.58 (m, 2H), 1.49–1.37 (m, 4H), 1.26–1.24 (m, 1H), 1.14– 1.02 (m, 1H) ppm. LCMS: 97.9% purity; *m/z* 447.2 [M+H]⁺, R_T_ 1.99 min. HPLC: 99.1% purity; R_T_ 4.55 min (BAKERBOND 1.8 µm C18 100 mm × 2.1 mm; Mobile Phase A: 0.05% FA in Water; Mobile Phase B: 0.05% FA in Acetonitrile; Column Temperature: 50 °C; Flow Rate: 0.5 mL/min). Chiral HPLC: 99.4% purity; R_T_ 5.75 min (CHIRALPAK IK 250 × 4.6 mm 5 µm; Mobile Phase A: n-Hexane; Mobile Phase B: EtOH:MeOH (1:1); A/B: 20:80; Flow rate: 1 mL/min).

### Synthesis of (*S*)-*N*-(4-((2-(2-hydroxyethyl)piperidin-1-yl)sulfonyl)phenyl)-1-(trifluoromethyl)-1*H*-pyrazole-3-carboxamide (74)

Synthesised using the two-step procedure described for **63** using 1-(trifluoromethyl)-1*H*-pyrazole-3-carboxylic acid. Afforded **74** (17 mg) as a white solid. ¹H NMR (400 MHz, DMSO-d₆) δ = 10.80 (s, 1H), 8.69 (d, *J* = 2.9 Hz, 1H), 8.03 (d, *J* = 8.9 Hz, 2H), 7.80 (d, *J* = 8.9 Hz, 2H), 7.15 (d, *J* = 2.4 Hz, 1H), 4.39 (t, *J* = 5.1 Hz, 1H), 4.11–4.04 (m, 1H), 3.66 (dd, *J* = 3.1, 13.8 Hz, 1H), 3.40–3.33 (m, 2H), 2.98 (t, *J* = 12.6 Hz, 1H), 1.72–1.58 (m, 2H), 1.50–1.36 (m, 4H), 1.29–1.23 (m, 1H), 1.14– 1.04 (m, 1H) ppm. LCMS: 99.1% purity; *m/z* 447.3 [M+H]⁺, R_T_ 1.67 min. HPLC: 99.2% purity; R_T_ 4.74 min (BAKERBOND 1.8 µm C18 100 mm × 2.1 mm; Mobile Phase A: 0.05% FA in Water; Mobile Phase B: 0.05% FA in Acetonitrile; Flow Rate: 0.5 mL/min). Chiral HPLC: 98.0% purity; R_T_ 7.71 min (CHIRALPAK IH 250 × 4.6 mm 5 µm; Mobile Phase A: n-Hexane; Mobile Phase B: IPA; A/B: 50:50; Flow rate: 1 mL/min).

### Synthesis of (*S*)-*N*-(4-((2-(2-hydroxyethyl)piperidin-1-yl)sulfonyl)phenyl)-1-methyl-4-(trifluoromethyl)-1*H*-imidazole-2-carboxamide (75)

Synthesised using the two-step procedure described for **63** using 1-methyl-4-(trifluoromethyl)-1*H*-imidazole-2-carboxylic acid. Afforded **75** (12 mg) as a white solid. ¹H NMR (400 MHz, DMSO-d₆) δ = 10.86 (s, 1H), 8.16 (s, 1H), 8.09–8.03 (m, 2H), 7.81–7.76 (m, 2H), 4.39 (t, *J* = 5.1 Hz, 1H), 4.12–4.05 (m, 1H), 4.02 (s, 3H), 3.70–3.62 (m, 1H), 3.40–3.33 (m, 2H), 3.03–2.92 (m, 1H), 1.72–1.56 (m, 2H), 1.49–1.35 (m, 4H), 1.32–1.19 (m, 1H), 1.14–1.01 (m, 1H) ppm. LCMS: 99.7% purity; *m/z* 461.0 [M+H]⁺, R_T_ 2.18 min. HPLC: 98.2% purity; R_T_ 4.99 min (BAKERBOND 1.8 µm C18 100 mm × 2.1 mm; Mobile Phase A: 0.05% TFA in Water; Mobile Phase B: 0.05% TFA in Acetonitrile; Flow Rate: 0.5 mL/min). Chiral HPLC: 98.6% purity; R_T_ 8.56 min (CHIRALPAK IG 250 × 4.6 mm 5 µm; Mobile Phase A: n-Hexane; Mobile Phase B: EtOH:MeOH (1:1); A/B: 20:80; Flow rate: 1 mL/min).

### Synthesis of (*S*)-*N*-(4-((2-(2-hydroxyethyl)piperidin-1-yl)sulfonyl)phenyl)-1-(trifluoromethyl)-1*H*-pyrazole-4-carboxamide (76)

Synthesised using the two-step procedure described for **63** using 1-(trifluoromethyl)-1*H*-pyrazole-4-carboxylic acid. Afforded **76** (38 mg) as a white solid. ¹H NMR (400 MHz, DMSO-d₆) δ = 10.46 (s, 1H), 9.15 (s, 1H), 8.48–8.44 (m, 1H), 7.95–7.88 (m, 2H), 7.84–7.79 (m, 2H), 4.39 (t, *J* = 5.1 Hz, 1H), 4.11–4.04 (m, 1H), 3.66 (dd, *J* = 3.4, 14.1 Hz, 1H), 3.41–3.33 (m, 2H), 3.03–2.94 (m, 1H), 1.72–1.57 (m, 2H), 1.50–1.35 (m, 4H), 1.32–1.20 (m, 1H), 1.15–1.01 (m, 1H) ppm. LCMS: 98.6% purity; *m/z* 447.2 [M+H]⁺, R_T_ 1.63 min. HPLC: 97.4% purity; R_T_ 4.69 min (BAKERBOND 1.8 µm C18 100 mm × 2.1 mm; Mobile Phase A: 0.05% FA in Water; Mobile Phase B: 0.05% FA in Acetonitrile; Flow Rate: 0.5 mL/min). Chiral HPLC: 98.5% purity; R_T_ 8.25 min (CHIRALCEL OX-H 250 × 4.6 mm 5 µm; Mobile Phase A: n-Hexane; Mobile Phase B: IPA; A/B: 50:50; Flow rate: 1 mL/min).

### Synthesis of (*S*) and (*R*)-*N*-(4-((2-(2-hydroxyethyl)piperidin-1-yl)sulfonyl)phenyl)-1,3-dimethyl-1*H*-pyrazole-5-carboxamide (77 and 78)

To a stirred solution of 1,3-dimethyl-1*H*-pyrazole-5-carboxylic acid (100 mg, 0.75 mmol) in DMF (5 mL) was added DIPEA (0.26 mL, 1.50 mmol), HATU (400 mg, 1.00 mmol) and followed by **98** (200 mg, 0.50 mmol) at RT and the reaction mixture was stirred for 16 h. The reaction mixture was quenched with cool water (20 mL) and extracted with ethyl acetate (2 x 20 mL). Combined organic layer was dried over anhydrous Na_2_SO_4_ and concentrated into *vacuo*, the crude product was purified by medium pressure liquid chromatography, eluted with 3% methanol in DCM to obtain racemic product (40 mg, 19.6 %) as white solid, which was further purified by Chiral HPLC to afford **77** (5.1 mg) and **78** (6.1 mg). The absolute stereochemical configurations are unknown. Note: TBS deprotection was observed during the during the amidation step.

**77:** ¹H NMR (400 MHz, DMSO-d₆) δ = 10.44 (s, 1H), 7.94 (d, *J* = 8.8 Hz, 2H), 7.80 (d, *J* = 8.8 Hz, 2H), 6.87 (s, 1H), 4.39 (t, *J* = 5.0 Hz, 1H), 4.13–4.03 (m, 1H), 4.01 (s, 3H), 3.65 (d, *J* = 14.3 Hz, 1H), 3.40–3.34 (m, 2H), 2.98 (t, *J* = 13.1 Hz, 1H), 2.21 (s, 3H), 1.72–1.57 (m, 2H), 1.50–1.35 (m, 4H), 1.32–1.19 (m, 2H) ppm. LCMS: 99.5% purity; *m/z* 407.2 [M+H]⁺, R_T_ 1.90 min. HPLC: 99.6% purity; R_T_ 4.46 min (BAKERBOND 1.8 µm C18 100 mm × 2.1 mm; Mobile Phase A: 0.05% TFA in Water; Mobile Phase B: 0.05% TFA in Acetonitrile). Chiral HPLC: 100.0% purity; R_T_ 13.30 min (CHIRALCEL OX-H 250 × 4.6 mm 5 µm; Mobile Phase A: n-Hexane; Mobile Phase B: IPA; A/B: 50:50; Injection Volume: 10 µL).

**78:** ¹H NMR (400 MHz, DMSO-d₆) δ = 10.44 (s, 1H), 7.94 (d, *J* = 8.8 Hz, 2H), 7.80 (d, *J* = 8.8 Hz, 2H), 6.87 (s, 1H), 4.39 (t, *J* = 5.0 Hz, 1H), 4.13–4.03 (m, 1H), 4.01 (s, 3H), 3.65 (d, *J* = 14.3 Hz, 1H), 3.40–3.34 (m, 2H), 2.98 (t, *J* = 13.1 Hz, 1H), 2.21 (s, 3H), 1.72–1.57 (m, 2H), 1.50–1.35 (m, 4H), 1.32–1.19 (m, 2H) ppm. LCMS: 99.9% purity; *m/z* 407.2 [M+H]⁺, R_T_ 1.90 min. HPLC: 98.6% purity; R_T_ 4.46 min (BAKERBOND 1.8 µm C18 100 mm × 2.1 mm; Mobile Phase A: 0.05% TFA in Water; Mobile Phase B: 0.05% TFA in Acetonitrile). Chiral HPLC: 100.0% purity; R_T_ 9.32 min (CHIRALCEL OX-H 250 × 4.6 mm 5 µm; Mobile Phase A: n-Hexane; Mobile Phase B: IPA; A/B: 50:50; Injection Volume: 10 µL).

### Synthesis of (*S*) and (*R*)-*N*-(4-((2-(2-hydroxyethyl)piperidin-1-yl)sulfonyl)phenyl)-1-methyl-1*H*-pyrazole-5-carboxamide (79 and 80)

To a stirred solution of 1-methyl-1H-pyrazole-5-carboxylic acid (76 mg, 0.60 mmol) in DMF (5 mL) was added DIPEA (0.26 mL, 1.50 mmol), HATU (0.40 g, 1.00 mmol) at 0 °C and stirred for 10 min. Then to the resulting reaction mixture was added **98** (200 mg, 0.50 mmol) at RT and stirred for 16 h. The reaction mixture was quenched with cool water (10 mL) and extracted with ethyl acetate (2 x 20 mL). Combined organic layer was dried over anhydrous Na_2_SO_4_ and concentrated under vacuum. The obtained crude product was purified by medium pressure liquid chromatography, eluted with 3% methanol in DCM to obtain racemic compound (80 mg, 40.6 %) as white solid, which was further purified by Chiral HPLC to afford **79** (11.6 mg) and **80** (15.4 mg). The absolute stereochemical configurations are unknown. Note: TBS deprotection was observed during the amidation step.

**79:** ¹H NMR (400 MHz, DMSO-d₆) δ = 10.50 (s, 1H), 7.97–7.92 (m, 2H), 7.83–7.78 (m, 2H), 7.57–7.54 (m, 1H), 7.12–7.08 (m, 1H), 4.39 (t, *J* = 5.1 Hz, 1H), 4.21–4.05 (m, 4H), 3.66 (dd, *J* = 3.2, 14.2 Hz, 1H), 3.40–3.33 (m, 2H), 3.04–2.93 (m, 1H), 1.73–1.57 (m, 2H), 1.50–1.35 (m, 4H), 1.31–1.22 (m, 1H), 1.12–0.99 (m, 1H) ppm. LCMS: 99.3% purity; *m/z* 393.0 [M+H]⁺, R_T_ 2.12 min. HPLC: 99.1% purity; R_T_ 4.30 min (BAKERBOND 1.8 µm C18 100 mm × 2.1 mm; Mobile Phase A: 0.05% TFA in Water; Mobile Phase B: 0.05% TFA in Acetonitrile). Chiral HPLC: 100.0% purity; R_T_ 14.73 min (CHIRALPAK IG 250 × 4.6 mm 5 µm; Mobile Phase: 100% ACN; Injection Volume: 10 µL).

**80:** ¹H NMR (400 MHz, DMSO-d₆) δ = 10.50 (s, 1H), 7.97–7.92 (m, 2H), 7.83–7.78 (m, 2H), 7.57–7.54 (m, 1H), 7.12–7.08 (m, 1H), 4.39 (t, *J* = 5.1 Hz, 1H), 4.21–4.05 (m, 4H), 3.66 (dd, *J* = 3.2, 14.2 Hz, 1H), 3.40–3.33 (m, 2H), 3.04–2.93 (m, 1H), 1.73–1.57 (m, 2H), 1.50–1.35 (m, 4H), 1.31– 1.22 (m, 1H), 1.12–0.99 (m, 1H) ppm. LCMS: 99.9% purity; *m/z* 393.2 [M+H]⁺, R_T_ 2.12 min. HPLC: 99.1% purity; R_T_ 4.30 min (BAKERBOND 1.8 µm C18 100 mm × 2.1 mm; Mobile Phase A: 0.05% TFA in Water; Mobile Phase B: 0.05% TFA in Acetonitrile). Chiral HPLC: 100.0% purity; R_T_ 10.14 min (CHIRALPAK IG 250 × 4.6 mm 5 µm; Mobile Phase: 100% ACN; Injection Volume: 10 µL).

### Synthesis of (*S*)-1,3-dimethyl-*N*-(4-((2-(2-morpholinoethyl)piperidin-1-yl)sulfonyl)phenyl)-1*H*-pyrazole-5-carboxamide (81)

#### Step 1: Synthesis of tert-butyl (S)-(4-((2-(2-hydroxyethyl)piperidin-1-yl)sulfonyl)phenyl)carbamate

##### 164

To a stirred solution of (S)-2-(piperidin-2-yl)ethan-1-ol (0.6 g, 4.55 mmol, 1 eq) in DCM (6 mL) were added N, N-Diisopropylethylamine (2.44 mL, 13.65 mmol, 3 eq) and tert-butyl (4-(chlorosulfonyl)phenyl)carbamate (1.35 g, 4.55 mmol, 1 eq) at 0 °C. The resulting reaction mixture was stirred at room temperature for 2 h. The reaction mixture was diluted with water (50 mL), extracted with DCM (2 x 50 mL). The combined organic layer was washed with brine (50 mL), dried over anhydrous Na_2_SO_4_, filtered and concentrated under vacuum to afford **164** (0.8 g, 44 %) as a white solid. The crude was used directly in the next step without further purification. LCMS: *m/z* 385.5 [M+H]^+^.

#### Step 2: Synthesis of tert-butyl (S)-(4-((2-(2-oxoethyl)piperidin-1-yl)sulfonyl)phenyl)carbamate

##### 165

To a stirred solution of 164 (0.6 g, 1.56 mmol, 1 eq) in DCM (5 mL) was added Dess-Martin Periodinane (0.99 g, 2.34 mmol, 1.5 eq)) at 0 °C. The resulting reaction mixture was stirred at room temperature for 3 h. The reaction mixture was quenched with hypo solution and extracted with DCM (2 x 50 mL). The combined organic layer was washed with sodium bicarbonate solution (50 mL), brine (50 mL) and dried over Na_2_SO_4_, filtered and concentrated under vacuum to afford **165** (0.60 g, crude) as a white solid. The crude was used directly in the next step without further purification. LCMS: *m/z* 383.0 [M+H]^+^.

#### Step 3: Synthesis of tert-butyl (S)-(4-((2-(2-morpholinoethyl)piperidin-1-yl)sulfonyl)phenyl)carbamate

##### 166

To a stirred solution of **165** (550 mg, 1.43 mmol, 1 eq) in DCM (10 mL) was added morpholine (150 mg, 1.72 mmol, 1.2 eq) and sodium triacetoxyborohydride (145 mg, 2.86 mmol, 2 eq) at 0 °C. The resulting reaction mixture was stirred at room temperature for 16 h. The reaction mixture was diluted with water (50 mL) and extracted by DCM (2 x 50 mL). The combined organic layer was washed with brine (50 mL), dried over anhydrous Na_2_SO_4_, filtered, and concentrated under vacuum to obtain crude. The crude was purified by combi flash column chromatography: eluted with 5% MeOH in DCM to afford **166** (350 mg, 87%) as a white solid. LCMS: *m/z* 454.3 [M+H]^+^.

#### Step 4: Synthesis of (S)-4-((2-(2-morpholinoethyl)piperidin-1-yl)sulfonyl)aniline

##### 167

To a stirred solution of **166** (350 mg, 0.77 mmol, 1 eq) in DCM (5 mL) was added trifluoro acetic acid (3 mL) at 0 °C. The resulting reaction mixture was stirred at room temperature for 3 h. The reaction mixture was concentrated under vacuum to obtain crude compound. The crude material was triturated with diethyl ether and dried under vacuum to afford **167** (250 mg, 83%) as a white solid. LCMS: *m/z* 354.4 [M+H]^+^.

### Synthesis of (S)-1,3-dimethyl-N-(4-((2-(2-morpholinoethyl)piperidin-1-yl)sulfonyl)phenyl)-1H-pyrazole-5-carboxamide (81)

To a stirred solution of 2,5-dimethylpyrazole-3-carboxylic acid (100 mg, 0.71 mmol, 1 eq) in DCM (5 mL), was added oxalyl chloride (0.096 ml, 1.07 mmol, 1.5 eq) at 0 °C and stirred for 30 min. The reaction mixture was evaporated under vacuum and the obtained crude was dissolved in DCM (5 mL), followed by DIPEA (0.381 ml, 2.13 mmol, 3 eq) and **167** (250 mg, 0.71 mmol, 1 eq) were added at 0 °C. The resulting reaction mixture was stirred at room temperature for 3 h. The progress of the reaction was monitored by TLC. After complete consumption of starting materials, the reaction mixture was diluted with water (50 mL) and extracted by DCM (2x50 mL). The combined organic layer was dried over anhydrous Na_2_SO_4_, filtered, and concentrated under vacuum to obtain crude. The crude was purified by combi flash column chromatography eluted with 5% MeOH in DCM to afford **81** (25 mg, 71 %) as a white solid. ¹H NMR (400 MHz, DMSO-d₆) δ = 10.45 (s, 1H), 7.94 (dd, *J* = 2.00, 6.80 Hz, 2H), 7.79 (dd, *J* = 2.00, 7.00 Hz, 2H), 6.87 (s, 1H), 4.00 (s, 3H), 3.96 (q, *J* = 6.80 Hz, 1H), 3.98–3.94 (m, 1H), 3.54 (t, *J* = 4.40 Hz, 4H), 3.00 (t, *J* = 14.00 Hz, 1H), 2.27 (br s, 4H), 2.22 (s, 3H), 2.21–2.17 (m, 2H), 1.68–1.59 (m, 2H), 1.50–1.43 (m, 4H), 1.40–1.37 (m, 1H), 1.29–1.27 (m, 1H) ppm. ¹³C NMR (100 MHz, DMSO-d₆) δ = 158.4, 145.4, 142.2, 135.8, 135.4, 127.7, 120.0, 107.7, 66.2, 55.3, 53.3, 50.7, 41.1, 38.6, 26.8, 25.8, 24.0, 17.9, 13.0 ppm. LCMS: 98.4% purity; *m/z* 476.3 [M+H]⁺, R_T_ 1.12 min (CORTECS C18 3 × 30 mm 1.6 µm; Mobile Phase A: 0.05% FA in Water; Mobile Phase B: 0.05% FA in ACN; Flow rate: 0.85 mL/min; Column Oven Temp. 45 °C). HPLC: 97.1% purity; R_T_ 7.26 min (X-Bridge C18 5 µm 150 mm × 4.6 mm; Mobile Phase A: 5 mM ammonium bicarbonate in Water; Mobile Phase B: ACN; Flow rate: 1.0 mL/min). Chiral HPLC: 99.4% purity; R_T_ 9.36 min (CHIRALPAK IK 250 × 4.6 mm 5 µm; Mobile Phase A: n-Hexane; Mobile Phase B: EtOH:MeOH (50:50); A/B: 50:50; Flow rate: 1.0 mL/min). HRMS (ESI⁺): Calculated for C₂₃H₃₄N₅O₄S 476.2326; found 476.2314 [M+H]⁺.

## Acknowledgements

This work was supported by the Gates Foundation (Investment ID: INV-048938). The conclusions and opinions expressed in this work are those of the author(s) alone and shall not be attributed to the Foundation. Under the grant conditions of the Foundation, a Creative Commons Attribution 4.0 License has already been assigned to the Author Accepted Manuscript version that might arise from this submission. Please note works submitted as a preprint have not undergone a peer review process. We thank Professor Dr. Chan Yoke-Fun of University of Malaya for kindly providing Nipah virus Malaysia strain. We thank Dr. Kenneth Powell and Dr. Stuart Cockerill for helpful advice and comments at the commencement of the project.

## References

(1) Chua, K. B.; Bellini, W. J.; Rota, P. A.; Harcourt, B. H.; Tamin, A.; Lam, S. K.; Ksiazek, T. G.; Rollin, P. E.; Zaki, S. R.; Shieh, W.-J.; Goldsmith, C. S.; Gubler, D. J.; Roehrig, J. T.; Eaton, B.; Gould, A. R.; Olson, J.; Field, H.; Daniels, P.; Ling, A. E.; Peters, C. J.; Anderson, L. J.; Mahy, B. W. J. Nipah Virus: A Recently Emergent Deadly Paramyxovirus. Science 2000, 288 (5470), 1432–1435. 10.1126/science.288.5470.1432

(2) Nipah virus. https://www.who.int/news-room/fact-sheets/detail/nipah-virus (accessed 2025-10-04)

(3) Chua, K. B.; Goh, K. J.; Wong, K. T.; Kamarulzaman, A.; Tan, P. S.; Ksiazek, T. G.; Zaki, S. R.; Paul, G.; Lam, S. K.; Tan, C. T. Fatal Encephalitis Due to Nipah Virus among Pig-Farmers in Malaysia. Lancet 1999, 354 (9186), 1257–1259. 10.1016/S0140-6736(99)04299-3

(4) Ganguly, A.; Mahapatra, S.; Ray, S.; Chattopadhyay, S.; Islam, Md. J.; Garai, S.; Dutta, T. K.; Chattaraj, M.; Chattaraj, S. The Rising Threat of Nipah Virus: A Highly Contagious and Deadly Zoonotic Pathogen. Virology Journal 2025, 22 (1), 139. 10.1186/s12985-025-02728-4

(5) Banerjee, S.; Niyas, V. K. M.; Soneja, M.; Shibeesh, A. P.; Basheer, M.; Sadanandan, R.; Wig, N.; Biswas, A. First Experience of Ribavirin Postexposure Prophylaxis for Nipah Virus, Tried during the 2018 Outbreak in Kerala, India. J Infect 2019, 78 (6), 491–503. 10.1016/j.jinf.2019.03.005

(6) Dawes, B. E.; Kalveram, B.; Ikegami, T.; Juelich, T.; Smith, J. K.; Zhang, L.; Park, A.; Lee, B.; Komeno, T.; Furuta, Y.; Freiberg, A. N. Favipiravir (T-705) Protects against Nipah Virus Infection in the Hamster Model. Sci Rep 2018, 8 (1), 7604. 10.1038/s41598-018-25780-3

(7) Lo, M. K.; Feldmann, F.; Gary, J. M.; Jordan, R.; Bannister, R.; Cronin, J.; Patel, N. R.; Klena, J. D.; Nichol, S. T.; Cihlar, T.; Zaki, S. R.; Feldmann, H.; Spiropoulou, C. F.; de Wit, E. Remdesivir (GS-5734) Protects African Green Monkeys from Nipah Virus Challenge. Sci Transl Med 2019, 11 (494), eaau9242. 10.1126/scitranslmed.aau9242

(8) White, L. K.; Yoon, J.-J.; Lee, J. K.; Sun, A.; Du, Y.; Fu, H.; Snyder, J. P.; Plemper, R. K. Nonnucleoside Inhibitor of Measles Virus RNA-Dependent RNA Polymerase Complex Activity. Antimicrobial Agents and Chemotherapy 2007, 51 (7), 2293–2303. 10.1128/AAC.00289-07

(9) Sun, A.; Chandrakumar, N.; Yoon, J.-J.; Plemper, R. K.; Snyder, J. P. Non-Nucleoside Inhibitors of the Measles Virus RNA-Dependent RNA Polymerase Complex Activity: Synthesis and in Vitro Evaluation. Bioorganic & Medicinal Chemistry Letters 2007, 17 (18), 5199–5203. 10.1016/j.bmcl.2007.06.084

(10) Sun, A.; Yoon, J.-J.; Yin, Y.; Prussia, A.; Yang, Y.; Min, J.; Plemper, R. K.; Snyder, J. P. Potent Non-Nucleoside Inhibitors of the Measles Virus RNA-Dependent RNA Polymerase Complex. J. Med. Chem. 2008, 51 (13), 3731–3741. 10.1021/jm701239a

(11) Ndungu, J. M.; Krumm, S. A.; Yan, D.; Arrendale, R. F.; Reddy, G. P.; Evers, T.; Howard, R.; Natchus, M. G.; Saindane, M. T.; Liotta, D. C.; Plemper, R. K.; Snyder, J. P.; Sun, A. Non- Nucleoside Inhibitors of the Measles Virus RNA-Dependent RNA Polymerase: Synthesis, Structure–Activity Relationships, and Pharmacokinetics. J. Med. Chem. 2012, 55 (9), 4220–4230. 10.1021/jm201699w

(12) Wittwer, K.; Anderson, D. E.; Pfeffermann, K.; Cox, R. M.; Wolf, J. D.; Santibanez, S.; Mankertz, A.; Plesker, R.; Sticher, Z. M.; Kolkykhalov, A. A.; Natchus, M. G.; Pfaller, C. K.; Plemper, R. K.; von Messling, V. Small-Molecule Polymerase Inhibitor Protects Non-Human Primates from Measles and Reduces Shedding. Nat Commun 2021, 12 (1), 5233. 10.1038/s41467-021-25497-4

(13) Wang, Y.; Zhao, L.; Zhang, Y.; Gao, X.; Wang, Y.; Shi, W.; Kornberg, R. D.; Zhang, H. Structures of the Measles Virus Polymerase Complex with Non-Nucleoside Inhibitors and Mechanism of Inhibition. Cell 2025, 188 (18), 4913–4923. 10.1016/j.cell.2025.06.017

(14) Chen, Z.; Quirit Dudley, J.; Deniston, C.; Buffalo, C. Z.; Patra, D.; Cao, D.; Hunt, J.; Rohaim, A.; Sengupta, D.; Wen, L.; Tsang, T.; Xie, L.; DiDonato, M.; Spraggon, G.; Clifton, M. C.; Jarrousse, N.; Straimer, J.; Liang, B. Cryo-EM Structures of Nipah Virus Polymerases and High-Throughput RdRp Assay Development Enable Anti-NiV Drug Discovery. Nat Commun 2025, 16 (1), 6655. 10.1038/s41467-025-61764-4

(15) Xue, L.; Gui, J.; Gao, S.; Gao, X.; Chang, T.; Pan, H.; Tang, J.; Zhang, M.; Li, Z.; Zou, B.; Zhao, H.; Wang, L.; Li, M.; Rong, L.; Plemper, R. K.; Chen, X.; He, J.; Pei, R.; Zhan, P.; Xiong, X. Differential Inhibition of Morbillivirus and Henipavirus Polymerases by ERDRP-0519 and Structure-Guided Inhibitor Optimization. Cell 2026, S0092867426004009. 10.1016/j.cell.2026.04.011

(16) Krumm, S. A.; Yan, D.; Hovingh, E. S.; Evers, T. J.; Enkirch, T.; Reddy, G. P.; Sun, A.; Saindane, M. T.; Arrendale, R. F.; Painter, G.; Liotta, D. C.; Natchus, M. G.; von Messling, V.; Plemper, R. K. An Orally Available, Small-Molecule Polymerase Inhibitor Shows Efficacy against a Lethal Morbillivirus Infection in a Large Animal Model. Sci Transl Med 2014, 6 (232), 232ra52. 10.1126/scitranslmed.3008517

(17) Jensen, K. S.; Adams, R.; Bennett, R. S.; Bernbaum, J.; Jahrling, P. B.; Holbrook, M. R. Development of a Novel Real-Time Polymerase Chain Reaction Assay for the Quantitative Detection of Nipah Virus Replicative Viral RNA. PLOS ONE 2018, 13 (6), e0199534. 10.1371/journal.pone.0199534

