## Supplementary Data for "Structure-Activity Relationships of ERDRP-0519 Analogues as Inhibitors of Nipah Virus"

### Supplementary information

#### Supplementary Tables

| Cmpd No. | Vero Cell %Viability at 20 µM | SMILES |
|---|---|---|
| **1** | 85.2 ± 3.3 (2) | O=C(C1=CC(C(F)(F)F)=NN1C)NC1=CC=C(S(=O)(N2[C@H](CCN3CCOCC3)CCCC2)=O)C=C1 |
| **2** | 76.2 | CN1N=C(C(F)(F)F)C=C1C(NC1=CC=C(S(=O)(N2CCCCC2CCNCCO)=O)C=C1)=O |
| **3** | 85.9 | CN1N=C(C(F)(F)F)C=C1C(NC1=CC=C(S(=O)(N2CCCC[C@H]2CN2CC3(COC3)C2)=O)C=C1)=O |
| **4** | 75 | CN1N=C(C(F)(F)F)C=C1C(NC1=CC=C(S(=O)(N2CCCC[C@@H]2CN2CC3(COC3)C2)=O)C=C1)=O |
| **5** | 85.2 | CN1N=C(C(F)(F)F)C=C1C(NC1=CC=C(S(=O)(N2CCCC[C@H]2CN(C)C)=O)C=C1)=O |
| **6** | 94 | CN1N=C(C(F)(F)F)C=C1C(NC1=CC=C(S(=O)(N2CCCC[C@@H]2CN(C)C)=O)C=C1)=O |
| **7** | 105 | CN1N=C(C(F)(F)F)C=C1C(NC1=CC=C(S(=O)(N2CCCC[C@@H]2CCN2CCOCC2)=O)C=C1)=O |
| **8** | 68.2 | CN1N=C(C(F)(F)F)C=C1C(NC1=CC=C(S(=O)(N2CCCCC2CCNC)=O)C=C1)=O |
| **9** | 72.2 | CN1N=C(C(F)(F)F)C=C1C(NC1=CC=C(S(=O)(N2CCCCC2CCN)=O)C=C1)=O |
| **10** | 80.5 | CN1N=C(C(F)(F)F)C=C1C(NC1=CC=C(S(=O)(N2CCCC[C@H]2CCNC2COC2)=O)C=C1)=O |
| **11** | 56.9 | CN1N=C(C(F)(F)F)C=C1C(NC1=CC=C(S(=O)(N2CCCC[C@@H]2CCNC2COC2)=O)C=C1)=O |
| **12** | 98.1 | CN1N=C(C(F)(F)F)C=C1C(NC1=CC=C(S(=O)(N2CCCC[C@@H]2CN2CCN(C)CC2)=O)C=C1)=O |
| **13** | 62.2 | CN1N=C(C(F)(F)F)C=C1C(NC1=CC=C(S(=O)(N2CCCC[C@H]2CN2CCOCC2)=O)C=C1)=O |
| **14** | 83.4 | CN1N=C(C(F)(F)F)C=C1C(NC1=CC=C(S(=O)(N2CCCC[C@@H]2CN2CCOCC2)=O)C=C1)=O |
| **15** | 93.1 | CN1N=C(C(F)(F)F)C=C1C(NC1=CC=C(S(=O)(N2CCCC[C@H]2CCN(C)C)=O)C=C1)=O |
| **16** | 83.7 | CN1N=C(C(F)(F)F)C=C1C(NC1=CC=C(S(=O)(N2CCCC[C@@H]2CCN(C)C)=O)C=C1)=O |
| **17** | 87.6 | CN1N=C(C(F)(F)F)C=C1C(NC1=CC=C(S(=O)(N2CCCC[C@H]2CCN2CCS(=O)(=O)CC2)=O)C=C1)=O |
| **18** | 90 | CN1N=C(C(F)(F)F)C=C1C(NC1=CC=C(S(=O)(N2CCCC[C@@H]2CCN2CCS(=O)(=O)CC2)=O)C=C1)=O |
| **19** | 77.9 | CN1N=C(C(F)(F)F)C=C1C(NC1=CC=C(S(=O)(N2CCCC[C@H]2CCNCCOC)=O)C=C1)=O |
| **20** | 78.7 | CN1N=C(C(F)(F)F)C=C1C(NC1=CC=C(S(=O)(N2CCCC[C@@H]2CCNCCOC)=O)C=C1)=O |
| **21** | 103 | CN1N=C(C(F)(F)F)C=C1C(NC1=CC=C(S(=O)(N2CCCC[C@H]2CCN2CC3(COC3)C2)=O)C=C1)=O |
| **22** | 93.6 | CN1N=C(C(F)(F)F)C=C1C(NC1=CC=C(S(=O)(N2CCCC[C@@H]2CCN2CC3(COC3)C2)=O)C=C1)=O |

| | | |
| --- | --- | --- |
| **23** | 90.8 | CN1N=C(C(F)(F)F)C=C1C(NC1=CC=C(S(=O)(N2CCCC[C@H]2CCN2CCN(C)CC2)=O)C=C1)=O |
| **24** | 90.4 | CN1N=C(C(F)(F)F)C=C1C(NC1=CC=C(S(=O)(N2CCCC[C@@H]2CCN2CCN(C)CC2)=O)C=C1)=O |
| **25** | 76.4 | CN1N=C(C(F)(F)F)C=C1C(NC1=CC=C(S(=O)(N2CCCC[C@H]2CCO)=O)C=C1)=O |
| **26** | 97.5 | CN1N=C(C(F)(F)F)C=C1C(NC1=CC=C(S(=O)(N2CCCC[C@@H]2CCO)=O)C=C1)=O |
| **27** | 94.6 | CN1N=C(C(F)(F)F)C=C1C(NC1=CC=C(S(=O)(N2CCCC[C@H]2CO)=O)C=C1)=O |
| **28** | 97.8 | CN1N=C(C(F)(F)F)C=C1C(NC1=CC=C(S(=O)(N2CCCC[C@@H]2CO)=O)C=C1)=O |
| **29** | 64 | CN1N=C(C(F)(F)F)C=C1C(NC1=CC=C(S(=O)(N2CCCCC2)=O)C=C1)=O |
| **30** | 88.7 | CN1C(C(NC2=CC=C(S(=O)(N3CC[C@@H](CCO)C3)=O)C=C2)=O)=CC(C(F)(F)F)=N1 |
| **31** | 100 | CN1C(C(NC2=CC=C(S(=O)(N3CC[C@H](CCO)C3)=O)C=C2)=O)=CC(C(F)(F)F)=N1 |
| **32** | 86.7 | CN1C(C(NC2=CC=C(S(=O)(N3CCC[C@H]3CCO)=O)C=C2)=O)=CC(C(F)(F)F)=N1 |
| **33** | 84.7 | CN1C(C(NC2=CC=C(S(=O)(N3CCC[C@@H]3CCO)=O)C=C2)=O)=CC(C(F)(F)F)=N1 |
| **34** | 96.4 | CN1C(C(NC2=CC=C(S(=O)(N3CCC[C@H]3CO)=O)C=C2)=O)=CC(C(F)(F)F)=N1 |
| **35** | 90.8 | CN1C(C(NC2=CC=C(S(=O)(N3CCC[C@@H]3CO)=O)C=C2)=O)=CC(C(F)(F)F)=N1 |
| **36** | 84 | CN1C(C(NC2=CC=C(S(=O)(N3CC[C@H](O)C3)=O)C=C2)=O)=CC(C(F)(F)F)=N1 |
| **37** | 85.5 | CN1C(C(NC2=CC=C(S(=O)(N3C[C@@H](CO)CC3)=O)C=C2)=O)=CC(C(F)(F)F)=N1 |
| **38** | 91.2 | CN1C(C(NC2=CC=C(S(=O)(N3CC[C@@H](O)C3)=O)C=C2)=O)=CC(C(F)(F)F)=N1 |
| **39** | 89 | CN1C(C(NC2=CC=C(S(=O)(N3C[C@H](CO)CC3)=O)C=C2)=O)=CC(C(F)(F)F)=N1 |
| **40** | 42.2 | O=C(C1=CC(C(F)(F)F)=NN1C)NC1=CC=C(S(N2CCCC2)(=O)=O)C=C1 |
| **41** | 84.5 | CN1C(C(NC2=CC=C(S(=O)(N3CCC[C@@H](CCO)C3)=O)C=C2)=O)=CC(C(F)(F)F)=N1 |
| **42** | 77.3 | CN1C(C(NC2=CC=C(S(=O)(N3CCC[C@H](CCO)C3)=O)C=C2)=O)=CC(C(F)(F)F)=N1 |
| **43** | 90.6 | CN1C(C(NC2=CC=C(S(=O)(N3CCC[C@H](CO)C3)=O)C=C2)=O)=CC(C(F)(F)F)=N1 |
| **44** | 89.1 | CN1C(C(NC2=CC=C(S(=O)(N3CCC[C@@H](CO)C3)=O)C=C2)=O)=CC(C(F)(F)F)=N1 |
| **45** | 82.4 | CN1C(C(NC2=CC=C(S(=O)(N3CCC[C@H](O)C3)=O)C=C2)=O)=CC(C(F)(F)F)=N1 |
| **46** | 92 | CN1C(C(NC2=CC=C(S(=O)(N3CCC[C@@H](O)C3)=O)C=C2)=O)=CC(C(F)(F)F)=N1 |
| **47** | 90.9 | CN1N=C(C(F)(F)F)C=C1C(NC1=CC=C(CC(N2CCCC[C@H]2CCO)=O)C=C1)=O |
| **48** | 79 | CN1C(NC(C2=CC=C(S(N3CCCC[C@H]3CCO)(=O)=O)C=C2)=O)=CC(C(F)(F)F)=N1 |

| | | |
|---|---|---|
| **49** | 97.5 | FC(F)(F)C1=NN(C)C(C(NC2=CC=C(CS(N3CCCC[C@H]3CCO)(=O)=O)C=C2)=O)=C1 |
| **50** | 78 | O=S(C1=CC=C(NC(NC2=CC(C(F)(F)F)=NN2C)=O)C=C1)(N1CCCC[C@H]1CCO)=O |
| **51** | 100 | O=S(C1=CC=C(CNC(C2=CC(C(F)(F)F)=NN2C)=O)C=C1)(N1CCCC[C@H]1CCO)=O |
| **52** | 102 | O=C(C1=CC(C(F)(F)F)=NN1C)N(C)C1=CC=C(S(N2CCCC[C@H]2CCO)(=O)=O)C=C1 |
| **53** | 81.7 | O=S(C1=CC=C(NC(CC2=CC(C(F)(F)F)=NN2C)=O)C=C1)(N1CCCC[C@H]1CCO)=O |
| **54** | 79.9 | O=C(NC1=CC=C(C(N2[C@H](CCO)CCCC2)=O)C=C1)C1=CC(C(F)(F)F)=NN1C |
| **55** | 82.1 | O=C(NC1=CC=C(C(N2[C@@H](CCO)CCCC2)=O)C=C1)C1=CC(C(F)(F)F)=NN1C |
| **56** | 87 | O=C(C1=CC(C(F)(F)F)=NN1C)NC1=C(F)C=C(S(N2CCCC[C@H]2CCO)(=O)=O)C=C1 |
| **57** | 104 | O=C(C1=CC(C(F)(F)F)=NN1C)NC1=CC(C)=C(S(N2CCCC[C@H]2CCO)(=O)=O)C(C)=C1 |
| **58** | 86.5 | O=C(C1=CC(C(F)(F)F)=NN1C)NC1=CC(F)=C(S(N2CCCC[C@H]2CCO)(=O)=O)C=C1 |
| **59** | 95.1 | O=C(C1=CC(C(F)(F)F)=NN1C)NC1=CC(OC)=C(S(N2CCCC[C@H]2CCO)(=O)=O)C=C1 |
| **60** | 88.9 | O=C(C1=CC(C(F)(F)F)=NN1C)NC1=CC(C)=C(S(N2CCCC[C@H]2CCO)(=O)=O)C=C1 |
| **61** | 84.5 | O=C(C1=CC(C(F)(F)F)=NN1C)NC1=C(C)C=C(S(N2CCCC[C@H]2CCO)(=O)=O)C=C1 |
| **62** | 120 | O=C(C1=CC(C(F)(F)F)=NN1C)NC1=C(OC)C=C(S(N2CCCC[C@H]2CCO)(=O)=O)C=C1 |
| **63** | 82.2 | O=C(C1=C(C(F)(F)F)C=NN1C)NC1=CC=C(S(N2CCCC[C@H]2CCO)(=O)=O)C=C1 |
| **64** | 76.4 | O=S(C1=CC=C(NC(C2CC2)=O)C=C1)(N1CCCC[C@H]1CCO)=O |
| **65** | 70.2 | O=S(C1=CC=C(NC(C)=O)C=C1)(N1CCCC[C@H]1CCO)=O |
| **66** | 90.9 | O=C(C1=CC(C(F)(F)F)=NN1)NC1=CC=C(S(N2CCCC[C@H]2CCO)(=O)=O)C=C1 |
| **67** | 78.8 | O=C(C1=NNC=C1)NC1=CC=C(S(N2CCCC[C@H]2CCO)(=O)=O)C=C1 |
| **68** | 78.8 | O=C(C1=CC(C(F)(F)F)=NO1)NC1=CC=C(S(N2CCCC[C@H]2CCO)(=O)=O)C=C1 |
| **69** | 93.1 | O=C(C1=CC=C(C(F)(F)F)C=C1)NC1=CC=C(S(N2CCCC[C@H]2CCO)(=O)=O)C=C1 |
| **70** | 85.2 | O=C(C1=CC=CC=C1C(F)(F)F)NC1=CC=C(S(N2CCCC[C@H]2CCO)(=O)=O)C=C1 |
| **71** | 78.9 | O=C(C1=CC=CC(C(F)(F)F)=C1)NC1=CC=C(S(N2CCCC[C@H]2CCO)(=O)=O)C=C1 |
| **72** | 88.4 | O=C(NC1=CC=C(S(N2CCCC[C@H]2CCO)(=O)=O)C=C1)C1=CC=CC=C1 |
| **73** | 79.2 | O=C(C1=CN(C(F)(F)F)C=N1)NC1=CC=C(S(N2CCCC[C@H]2CCO)(=O)=O)C=C1 |
| **74** | 105 | O=C(C1=NN(C(F)(F)F)C=C1)NC1=CC=C(S(N2CCCC[C@H]2CCO)(=O)=O)C=C1 |
| **75** | 100 | O=C(C1=NC(C(F)(F)F)=CN1C)NC1=CC=C(S(N2CCCC[C@H]2CCO)(=O)=O)C=C1 |

| | | |
|---|---|---|
| **76** | 89 | O=C(C1=CN(C(F)(F)F)N=C1)NC1=CC=C(S(N2CCCC[C@H]2CCO)(=O)=O)C=C1 |
| **77** | 79.2 | CN1N=C(C)C=C1C(NC1=CC=C(S(=O)(N2CCCC[C@H]2CCO)=O)C=C1)=O |
| **78** | 74.2 | CN1N=C(C)C=C1C(NC1=CC=C(S(=O)(N2CCCC[C@@H]2CCO)=O)C=C1)=O |
| **79** | 80.7 | CN1N=CC=C1C(NC1=CC=C(S(=O)(N2CCCC[C@H]2CCO)=O)C=C1)=O |
| **80** | 81.9 | CN1N=CC=C1C(NC1=CC=C(S(=O)(N2CCCC[C@@H]2CCO)=O)C=C1)=O |
| **81** | 89.8 | CN1N=C(C)C=C1C(NC1=CC=C(S(=O)(N2CCCC[C@H]2CCN2CCOCC2)=O)C=C1)=O |

**Supplementary Table 1** SMILES strings and Vero cell single point viability of compounds at 20 µM for all compounds described in this publication.

| Cmpd No. | NiV-M %Inhibition at 20 µM | NiV-RdRp %Inhibition at 10 µM |
|---|---|---|
| **52** | 9.62 | 6.62 |
| **65** | 5.11 | -4.9 |
| **58** | 40.4 | 59.5 |
| **59** | 35.5 | 55.1 |
| **30** | 32.4 | 32.5 |
| **31** | 28.8 | 35.5 |
| **32** | 43.2 | 29.2 |
| **33** | 31.6 | 30.6 |
| **34** | 33 | 40.2 |
| **35** | 38.2 | 33.1 |
| **36** | 20.2 | 10.5 |
| **41** | 42.7 | 53.4 |
| **42** | 59.7 | 72.5 |
| **77** | 19.2 | 13.7 |
| **78** | 5.39 | 0.178 |
| **43** | 24.5 | 32.6 |
| **44** | 40 | 57 |
| **45** | 20.3 | 24.1 |
| **46** | 41.3 | 36.4 |
| **37** | 28.1 | 23.2 |
| **39** | 21.6 | 24.6 |
| **5** | 37.4 | 6.95 |
| **6** | 31.7 | -4.85 |
| **13** | 30.4 | 26.7 |
| **14** | 5.07 | 13.4 |
| **15** | 47.5 | 35.5 |
| **16** | 13.8 | 10.5 |
| **17** | 37.8 | 49 |
| **18** | 6.3 | 17.5 |
| **23** | 44.3 | 44.6 |
| **24** | 15.9 | 16.7 |
| **81** | 19 | 14.8 |
| **25** | 51.8 | 55.2 |
| **26** | 31.6 | 50 |
| **27** | 38.9 | 38 |

| | | |
|---|---|---|
| **28** | 23 | 31.1 |
| **29** | 9.46 | 27.8 |
| **40** | 3.85 | 18.7 |
| **1** | 42.5 | 49.2 |

**Supplementary Table 2** Single-point NiV-M and NiV-RdRp data used to create main text **Error! Reference source not found..** Outliers are highlighted in red

#### Characterisation data

Full characterisation data for key compounds **1**, **15-18**, **23-29**, **32**, **40-42** and **81** are provided.

CCC-584-104829-001-018-Pk-2{ATMEDU22025-635550}   IN DMSO-d6
1H
FILE NO-131025BM129-635550
BRUKER 400 MHz
AMC-NMR-008

Sai Make it better together

Current Data Parameters

| | |
| --- | --- |
| NAME | 131025BM129-635550 |
| EXPNO | 200 |
| PROCNO | 1 |

F2 - Acquisition Parameters

| | |
| --- | --- |
| Date_ | 20251014 |
| Time | 4.45 |
| INSTRUM | Avance Neo |
| PROBHD | Z163739_1157 |
| PULPROG | zg30 |
| TD | 32786 |
| SOLVENT | DMSO |
| NS | 48 |
| DS | 0 |
| SWH | 8196.721 |
| FIDRES | 0.500013 |
| AQ | 1.9999460 |
| RG | 101 |
| DW | 0.000 |
| DE | 13.89 |
| TE | 298.1 |
| D1 | 2.00000000 |
| TD0 | 1 |
| SFO1 | 400.2324714 |
| NUC1 | 1H |
| P0 | 2.67 |
| P1 | 8.00 |
| PLW1 | 21.11700000 |

F2 - Processing parameters

| | | |
| --- | --- | --- |
| SI | 65536 | |
| SF | 400.2300036 | MHz |
| WDW | EM | |
| SSB | 0 | |
| LB | 0.30 | Hz |
| GB | 0 | |
| PC | 1.00 | |

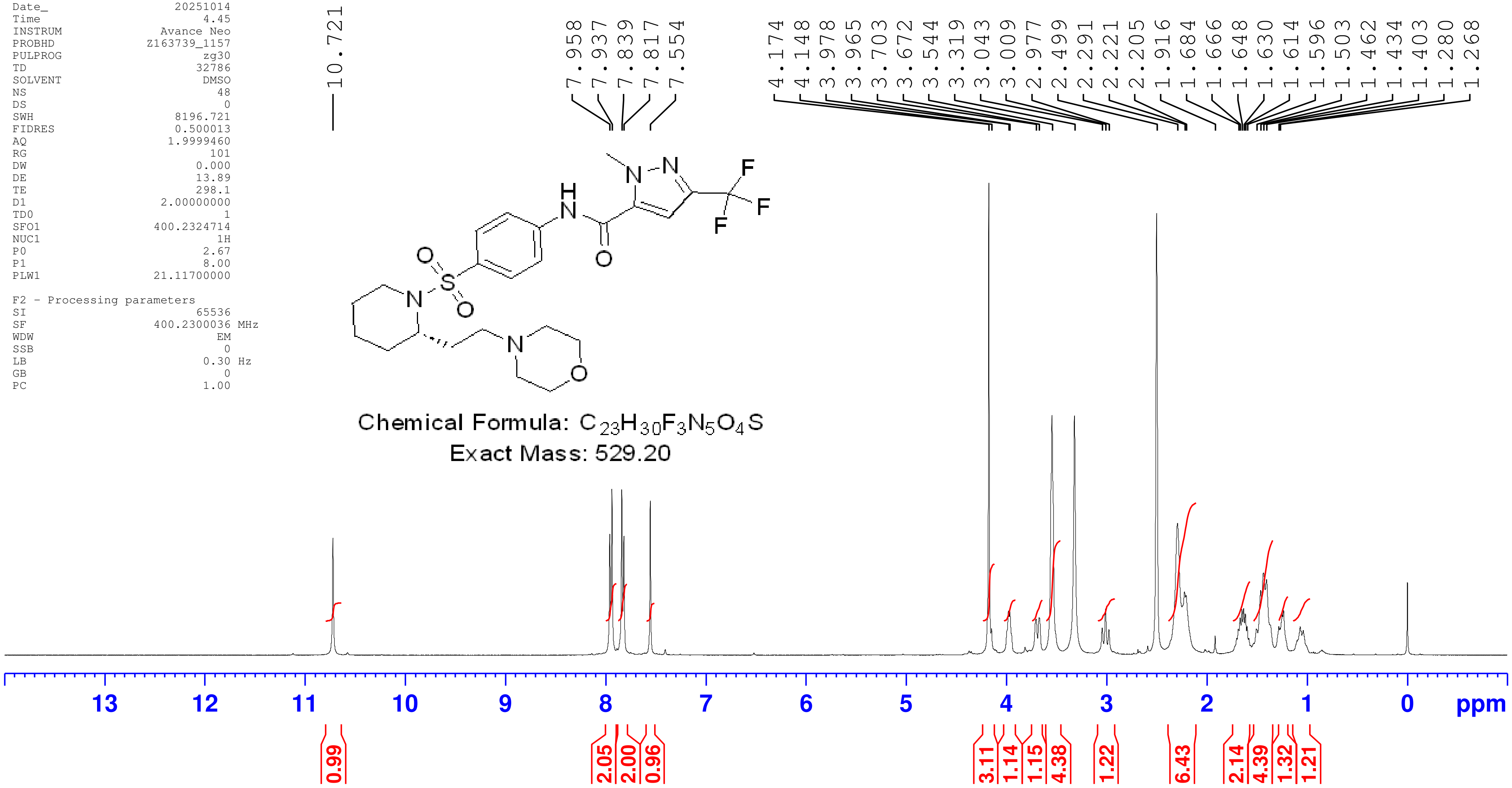

CCC-584-104829-001-018-Pk-2{ATMEDU22025-635550} IN DMSO-d6
C13 EXPT
FILE NO-131025BM129-635550
BRUKER 400 MHz
AMC-NMR-008

Sai
Make it better together

Current Data Parameters

| | |
|---|---|
| NAME | 131025BM129- 635550 |
| EXPNO | 201 |
| PROCNO | 1 |

F2 - Acquisition Parameters

| | |
|---|---|
| Date_ | 20251014 |
| Time | 7.25 |
| INSTRUM | Avance Neo |
| PROBHD | Z163739_1157 |
| PULPROG | zgpg30 |
| TD | 65536 |
| SOLVENT | DMSO |
| NS | 2800 |
| DS | 4 |
| SWH | 25000.000 |
| FIDRES | 0.762939 |
| AQ | 1.3107200 |
| RG | 101 |
| DW | 0.000 |
| DE | 6.50 |
| TE | 298.1 |
| D1 | 2.00000000 |
| D11 | 0.03000000 |
| TD0 | 1 |
| SFO1 | 100.6479773 |
| NUC1 | 13C |
| P0 | 2.67 |
| P1 | 8.00 |
| PLW1 | 101.47000000 |
| SFO2 | 400.2316009 |
| NUC2 | 1H |
| CPDPRG2 | waltz65 |
| PCPD2 | 90.00 |
| PLW2 | 21.11700000 |
| PLW12 | 0.16685000 |
| PLW13 | 0.08392600 |

F2 - Processing parameters

| | |
|---|---|
| SI | 32768 |
| SF | 100.6379639 MHz |
| WDW | EM |
| SSB | 0 |
| LB | 2.00 Hz |
| GB | 0 |
| PC | 1.40 |

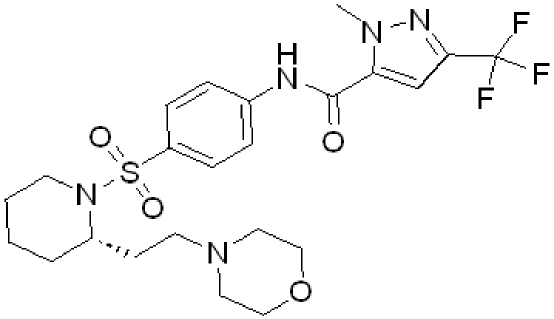

Chemical Formula: $C_{23}H_{30}F_3N_5O_4S$
Exact Mass: 529.20

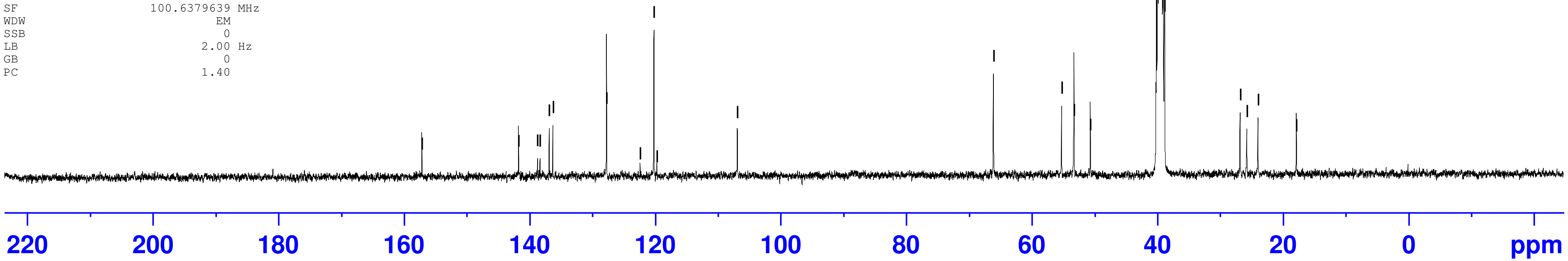

CCC_584_104829_001_018_PK_2 #1439-1474 RT: 3.69-3.76 AV: 7 NL: 8.81E8
T: FTMS + c ESI Full ms [100.0000-1000.0000]

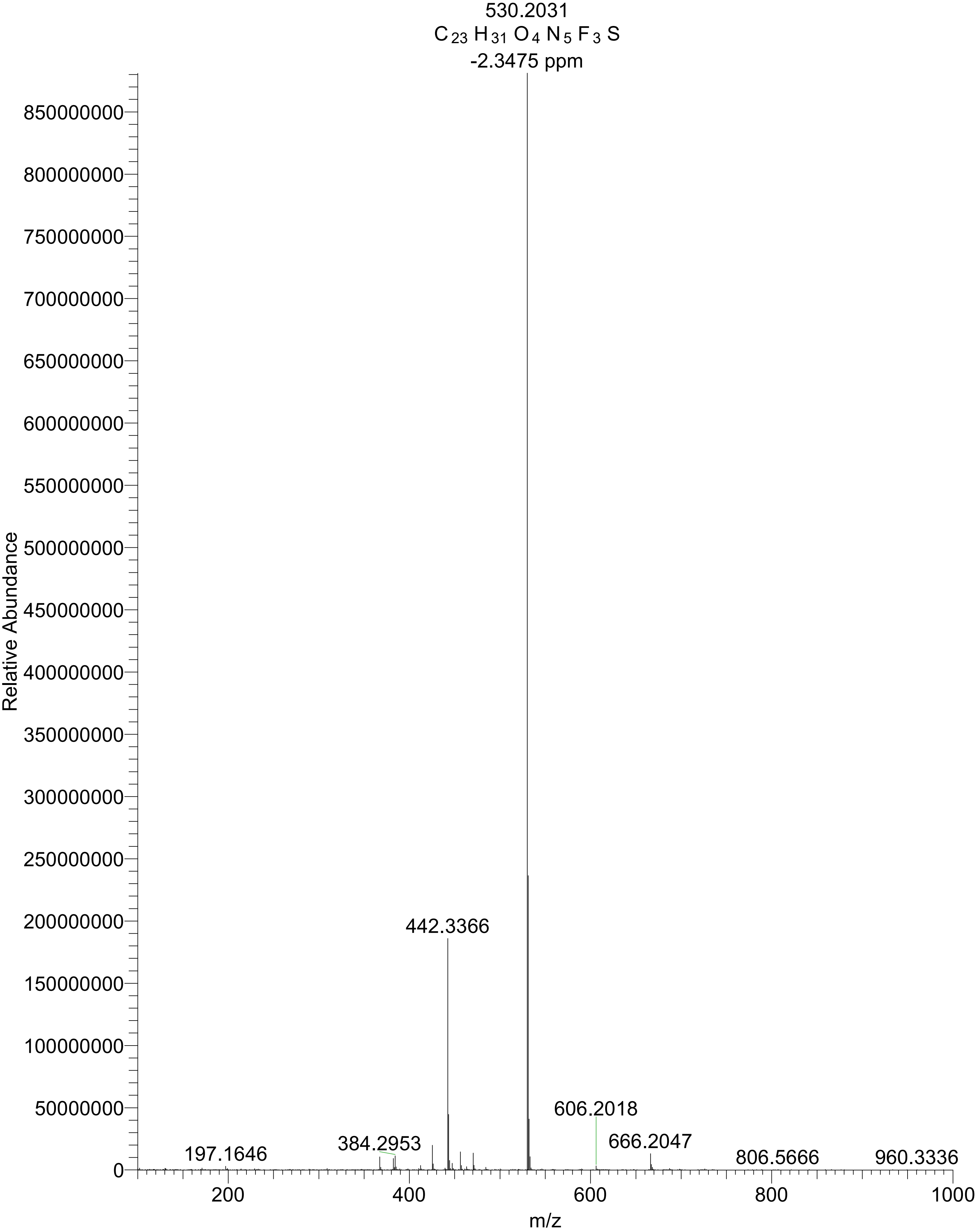

CCC_584_104829_001_018_PK_2 #1439-1474 RT: 3.69-3.76 AV: 7 NL: 8.81E8
T: FTMS + c ESI Full ms [100.0000-1000.0000]

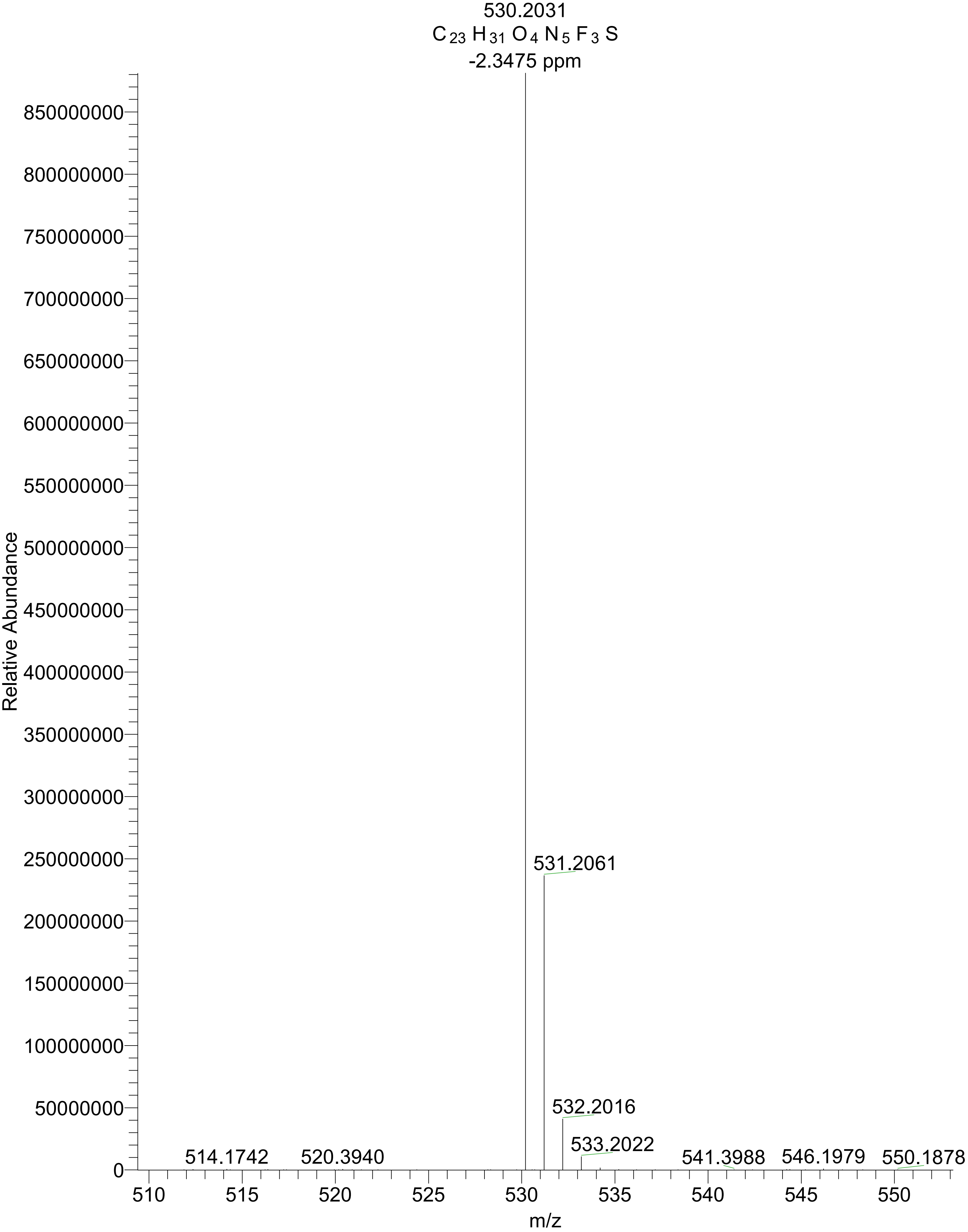

03102023_142A Sm (Mn, 3x3)

3: Diode Array
Range: 2.433e+1

| Time | Height | Area | Area% |
| --- | --- | --- | --- |
| 1.28 | 24078382 | 821349.44 | 97.87 |
| 1.51 | 326714 | 10603.82 | 1.26 |
| 1.56 | 193683 | 7313.60 | 0.87 |

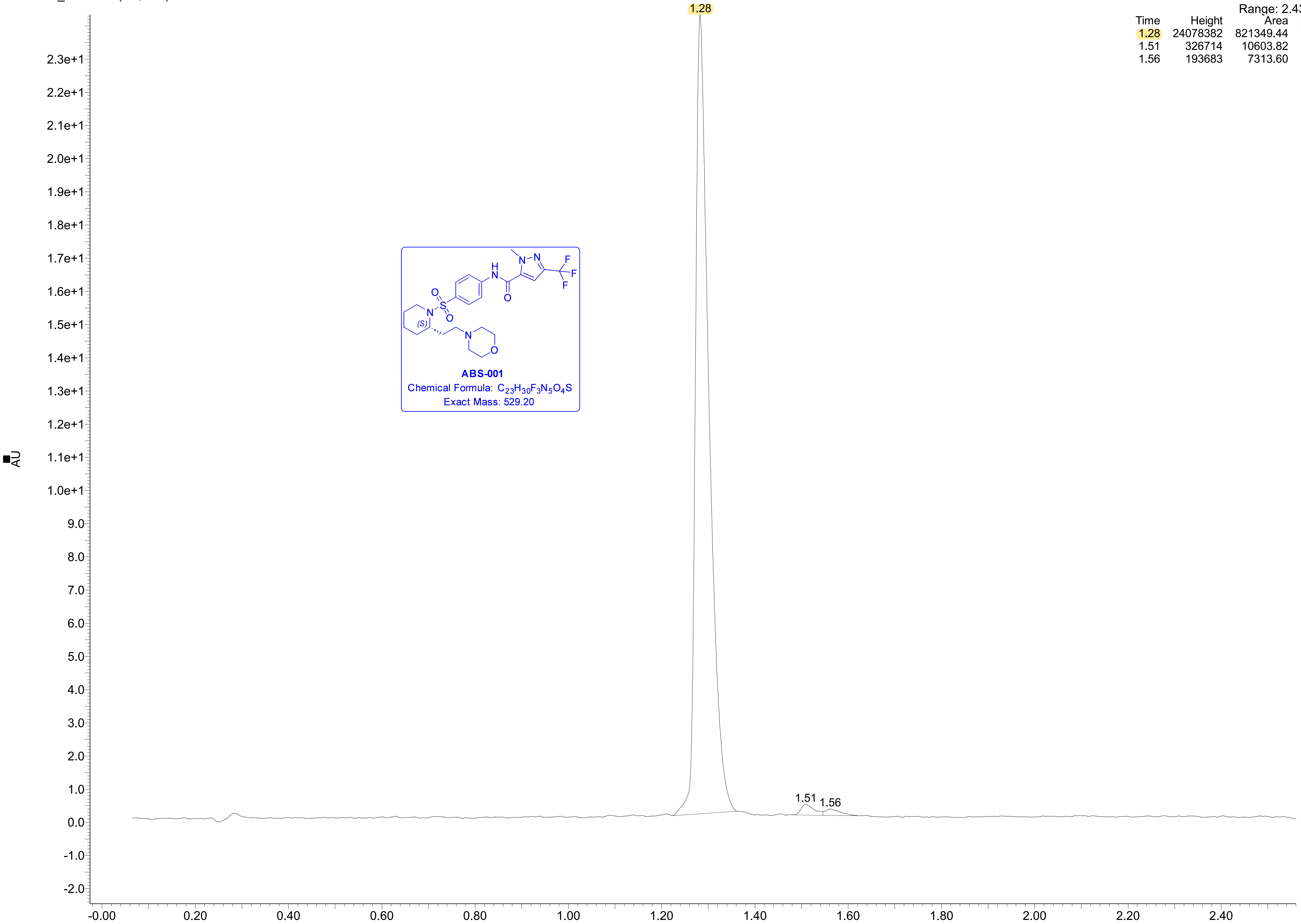

03102023_142A

1: Scan ES+
TIC
6.82e7

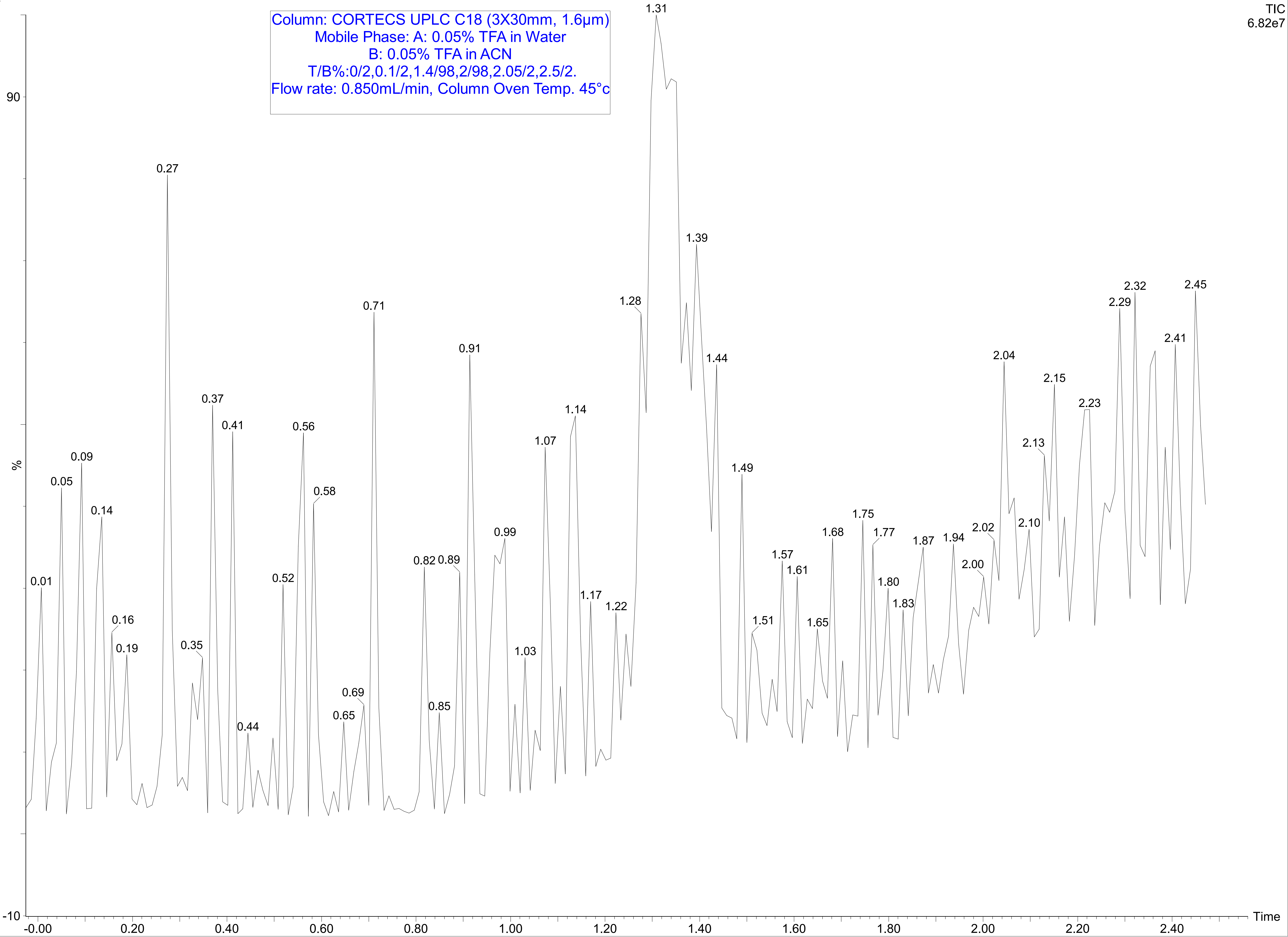

03102023_142A 144 (1.530)

1: Scan ES+
1.21e6

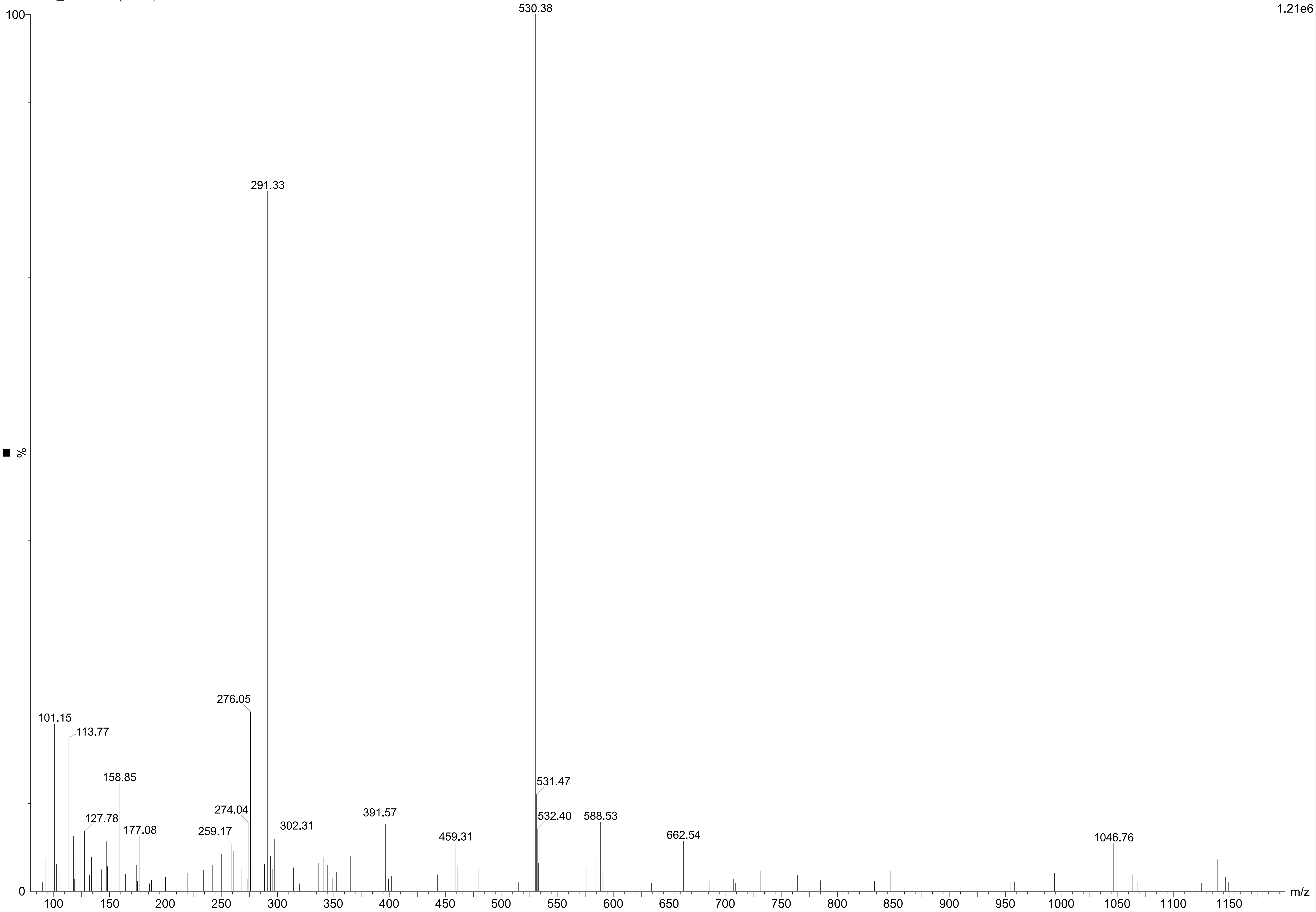

03102023_142A 124 (1.317)

1: Scan ES+
1.87e7

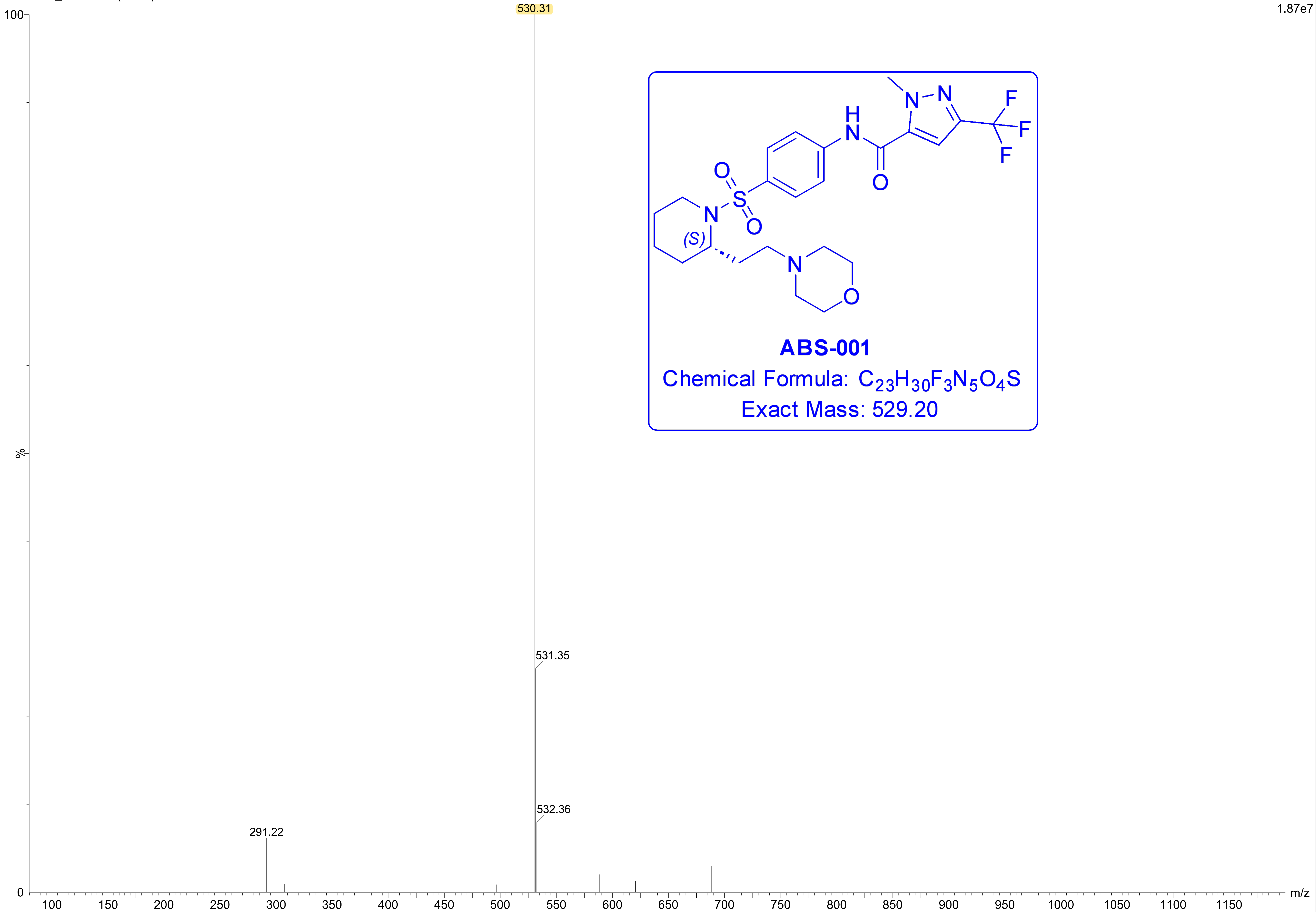

**ABS-001**

Chemical Formula: $C_{23}H_{30}F_3N_5O_4S$

Exact Mass: 529.20

### SAI LIFE SCIENCES LTD

Sai
Make it better together

#### HPLC REPORT

##### Sample Information

| | |
|---|---|
| Acquired by | : Admin |
| Date Acquired | : 10/3/2023 5:51:47 PM |
| Sample Name | : ATR |
| Sample ID | : 105604-001-043 |
| Data File | : 032.lcd |
| Method File | :HPLC-X-SELECT TFA C&D Port New.lcm |
| AR number | :ATMEDU22023-406848 |

Method:- HPLC_X-Select
Column : X-Select CSH C18 (4.6*150) mm 5u
Mobile Phase: A - 0.1% TFA in water
B - Acetonitrile
Inj Volume; 5.0μL,
Flow Rate: 1.2. mL/minute
Gradient program: Time(min)/ B Conc. : 0.01/5, 1.0/5, 8.0/100, 12.0/100, 14.0/5, 18.0/5

##### Chromatogram

ATR E:\AMC\AMC-HPLC-20\DATA\2023\OCT\03\032.lcd

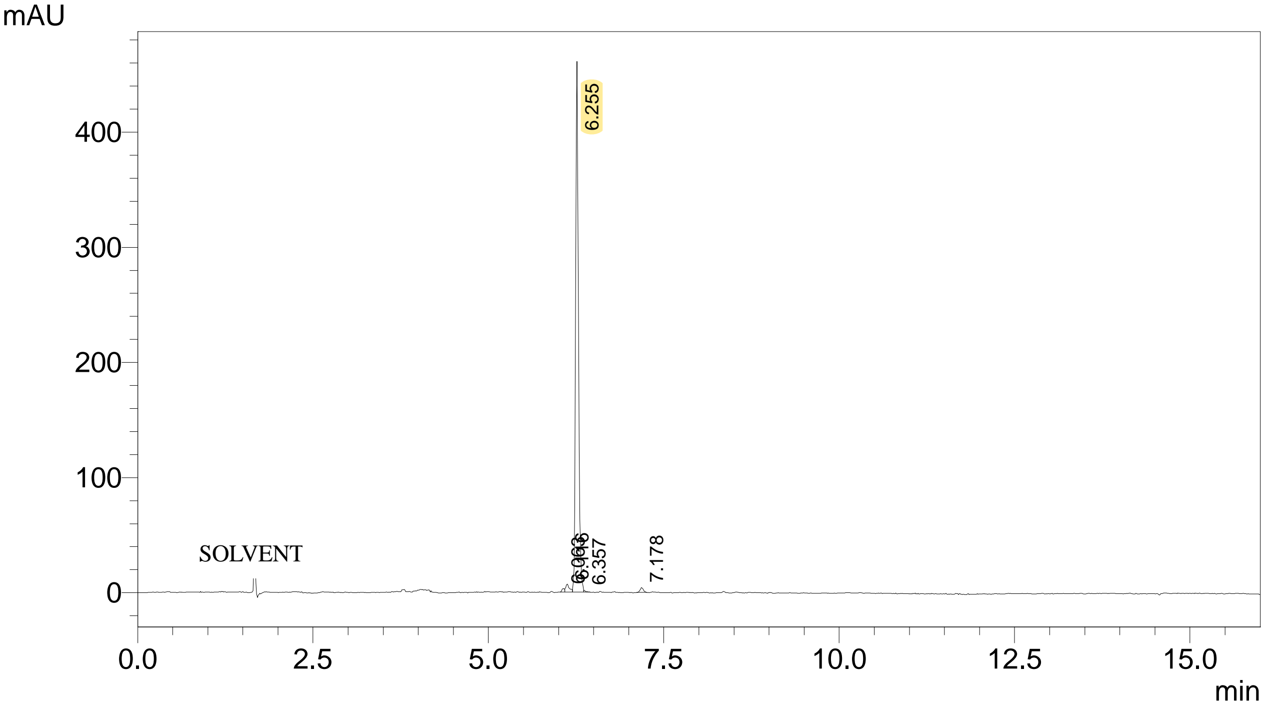

1 PDA Multi 1 / 210nm - 400nm 4nm

##### PeakTable

PDA Ch1 210nm - 400nm 4nm

| Peak# | Ret. Time | Area | Area % | Peak Purity Index |
|---|---|---|---|---|
| 1 | 6.063 | 8235 | 0.613 | 0.96032 |
| 2 | 6.116 | 24742 | 1.840 | 0.82360 |
| 3 | 6.255 | 1295564 | 96.368 | 0.99999 |
| 4 | 6.357 | 2394 | 0.178 | 1.00000 |
| 5 | 7.178 | 13451 | 1.001 | 0.99593 |

| Peak# | Ret. Time | Area | Area % | Peak Purity Index |
| --- | --- | --- | --- | --- |
| Total | | 1344387 | 100.000 | |

### D:\HPLC-01\DATA\2023\NOV-2023\27112023 A05.lcd

**Acquired by :LAXMI**
**Sample Name : CCC-584-104829-001-018-Pk-2**
**Sample ID : ATMEDU22023-530255**
**Vail # : 42**
**Injection Volume : 2 uL**
**Data File Name : 27112023 A05.lcd**
**Method File Name : CHIRAL-MET-A.lcm**
**Report File Name : Default.lcr**
**Data Acquired : 11/27/2023 10:47:39**
**Description : COLUMN : CHIRALPAK IG (250 X4.6mm,5µm)**
**Mobile phase A : 0.1%DEA in HEXANE**
**Mobile phase B:ETOH:MEOH(1:1)**
**A:B: 60:40**
**FLOW : 1.0 ml/min**
**PDA :IG-025**
**pur ref:513972**

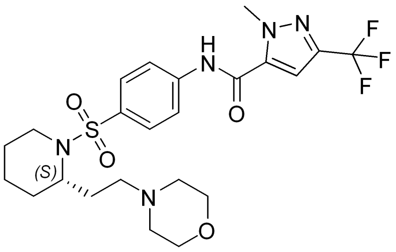

Exact Mass: 529.20

**ABS-001-Isomer-2**

**CCC-584-104829-001-018-Pk-2 D:\HPLC-01\DATA\2023\NOV-2023\27112023 A05.lcd**

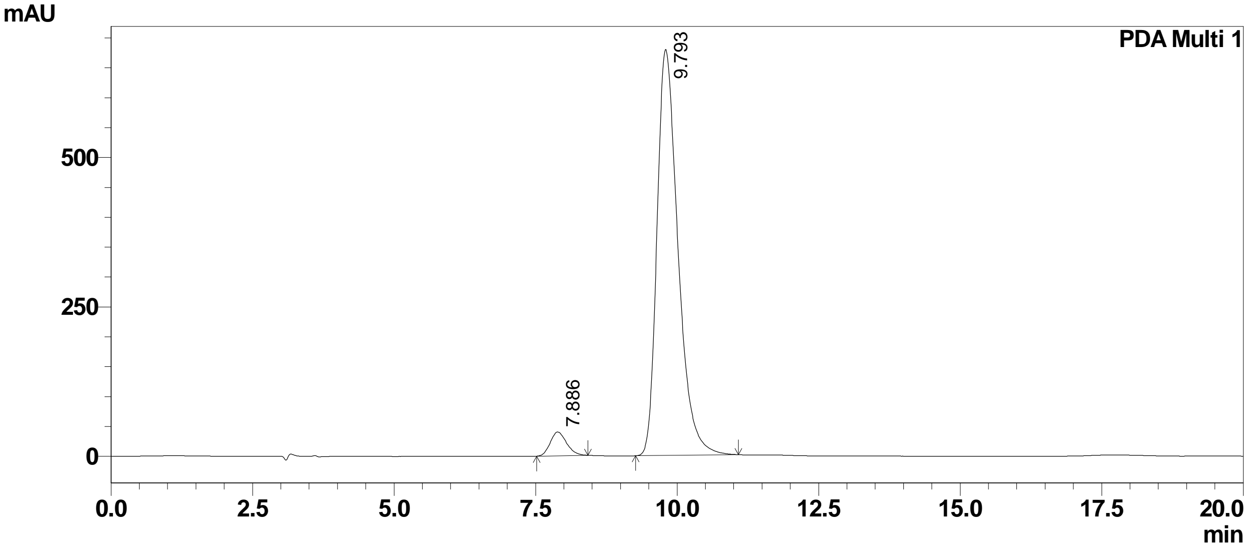

1 PDA Multi 1/285nm 4nm

#### PeakTable

**PDA Ch1 285nm 4nm**

| Peak# | Ret. Time | Area | Height | Area % |
|---|---|---|---|---|
| 1 | 7.886 | 802414 | 39772 | 4.382 |
| 2 | 9.793 | 17510914 | 679327 | 95.618 |
| Total | | 18313328 | 719100 | 100.000 |

105604-001-068-ISOMER2{ATMEDU22023-471397} IN DMSO-D6
FILE NO. BNM02311023BM086
BRUKER 400 MHz

Sai Make it better together

**Current Data Parameters**

| | |
|---|---|
| NAME | BNM02311023BM086 |
| EXPNO | 1 |
| PROCNO | 1 |

**F2 - Acquisition Parameters**

| | | |
|---|---|---|
| Date_ | 20231031 | |
| Time | 18.43 | h |
| INSTRUM | Avance Neo | |
| PROBHD | Z163739_0172 ( | |
| PULPROG | zg30 | |
| TD | 32668 | |
| SOLVENT | DMSO | |
| NS | 48 | |
| DS | 2 | |
| SWH | 8196.722 | Hz |
| FIDRES | 0.501820 | Hz |
| AQ | 1.9927480 | sec |
| RG | 101 | |
| DW | 61.000 | usec |
| DE | 13.89 | usec |
| TE | 300.2 | K |
| D1 | 2.00000000 | sec |
| TD0 | 1 | |
| SFO1 | 400.3024719 | MHz |
| NUC1 | 1H | |
| P0 | 2.67 | usec |
| P1 | 8.00 | usec |
| PLW1 | 22.38100052 | W |

**F2 - Processing parameters**

| | | |
|---|---|---|
| SI | 65536 | |
| SF | 400.3000027 | MHz |
| WDW | EM | |
| SSB | 0 | |
| LB | 0.30 | Hz |
| GB | 0 | |
| PC | 1.00 | |

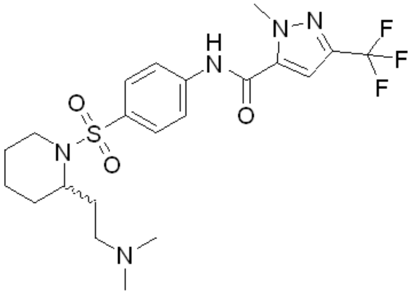

**ABS-020-Isomer-2**

Chemical Formula: $C_{21}H_{28}F_3N_5O_3S$
Exact Mass: 487.19

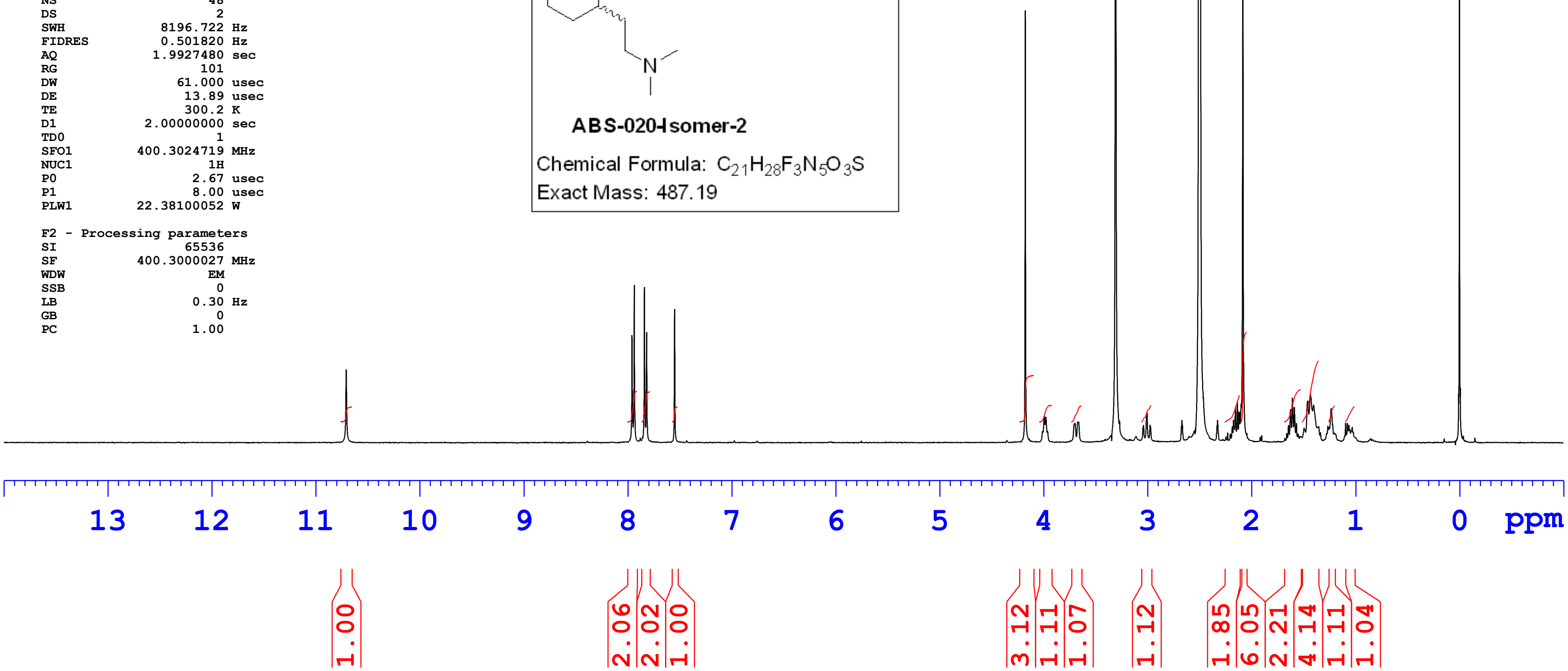

105604-001-068-ISOMER2{ATMEDU22025-654272} IN DMSO-d6
C13
FILE NO: 171025BM099-654272
BRUKER 400MHZ
AMC-NMR-09

Sai
Make it better together

| Current Data Parameters | |
|---|---|
| NAME | 171025BM099-654272 |
| EXPNO | 13 |
| PROCNO | 1 |

| F2 - Acquisition Parameters | |
|---|---|
| Date_ | 20251019 |
| Time | 21.26 |
| INSTRUM | Avance |
| PROBHD | Z163739_1187 |
| PULPROG | zgpg30 |
| TD | 65536 |
| SOLVENT | DMSO |
| NS | 5000 |
| DS | 4 |
| SWH | 23809.524 |
| FIDRES | 0.726609 |
| AQ | 1.3762560 |
| RG | 101 |
| DW | 0.000 |
| DE | 6.50 |
| TE | 298.2 |
| D1 | 2.00000000 |
| D11 | 0.03000000 |
| TD0 | 1 |
| SFO1 | 100.6731249 |
| NUC1 | 13C |
| P0 | 2.67 |
| P1 | 8.00 |
| PLW1 | 104.70000000 |
| SFO2 | 400.3316013 |
| NUC2 | 1H |
| CPDPRG2 | waltz65 |
| PCPD2 | 90.00 |
| PLW2 | 24.17200000 |
| PLW12 | 0.19099000 |
| PLW13 | 0.09606600 |

| F2 - Processing parameters | | |
|---|---|---|
| SI | 32768 | |
| SF | 100.6631082 | MHz |
| WDW | EM | |
| SSB | 0 | |
| LB | 2.00 | Hz |
| GB | 0 | |
| PC | 1.40 | |

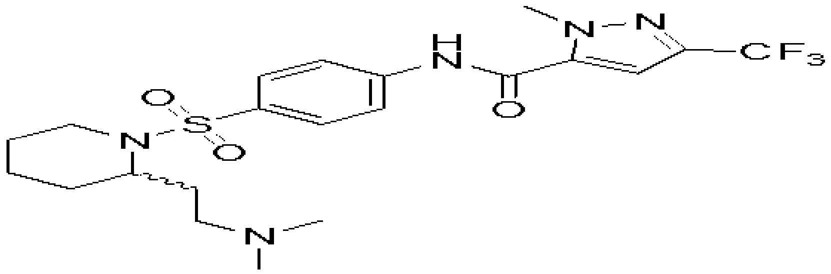

**ABS-020-Isomer-2**
Chemical Formula: $C_{21}H_{28}F_3N_5O_3S$
Exact Mass: 487.19

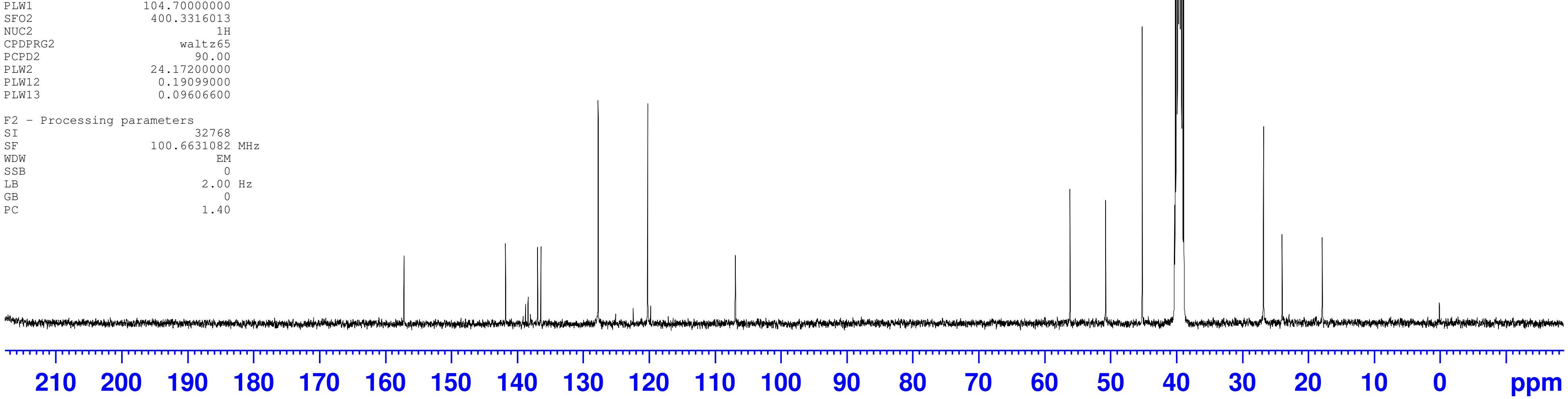

105604-001-068-ISOMER2 #699-726 RT: 1.23-1.27 AV: 7 NL: 4.63E8
T: FTMS + c ESI Full ms [100.0000-800.0000]

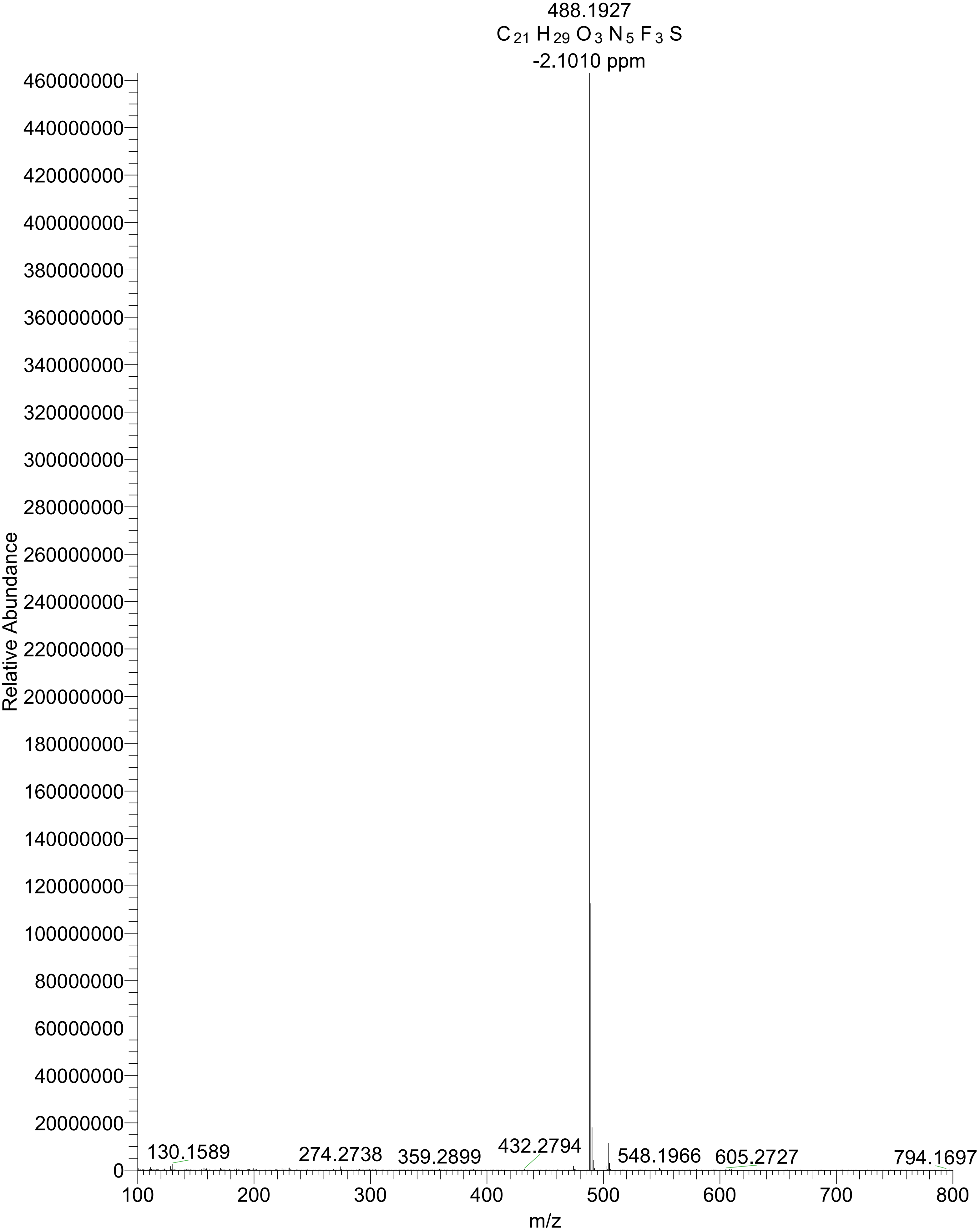

105604-001-068-ISOMER2 #699-726 RT: 1.23-1.27 AV: 7 NL: 4.63E8
T: FTMS + c ESI Full ms [100.0000-800.0000]

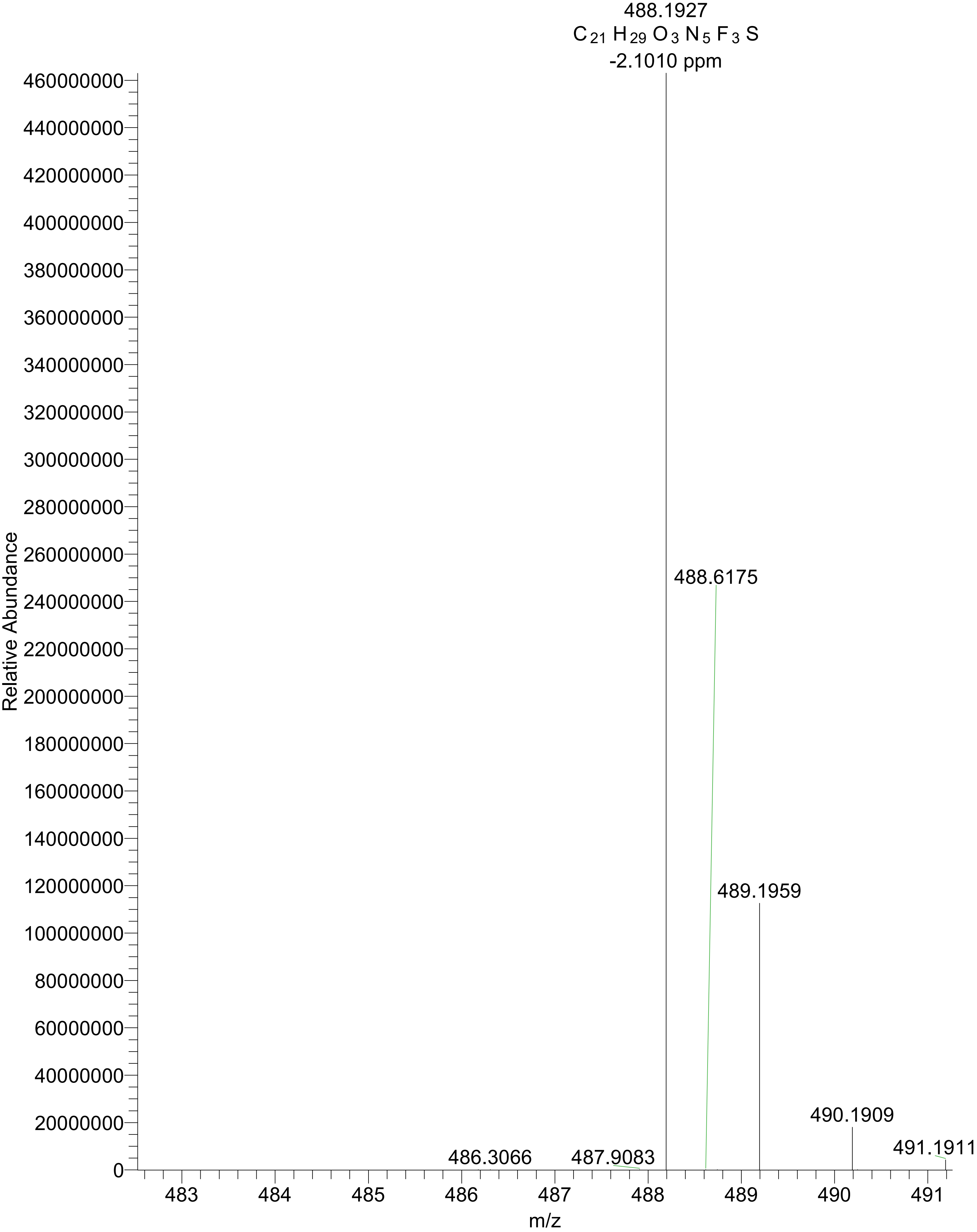

26102023_143A

3: Diode Array
Range: 1.135e+2

| Time | Height | Area | Area% |
|---|---|---|---|
| 1.13 | 572718 | 8405.27 | 0.29 |
| 1.26 | 113124472 | 2854683.25 | 98.62 |
| 1.38 | 1639161 | 31546.13 | 1.09 |

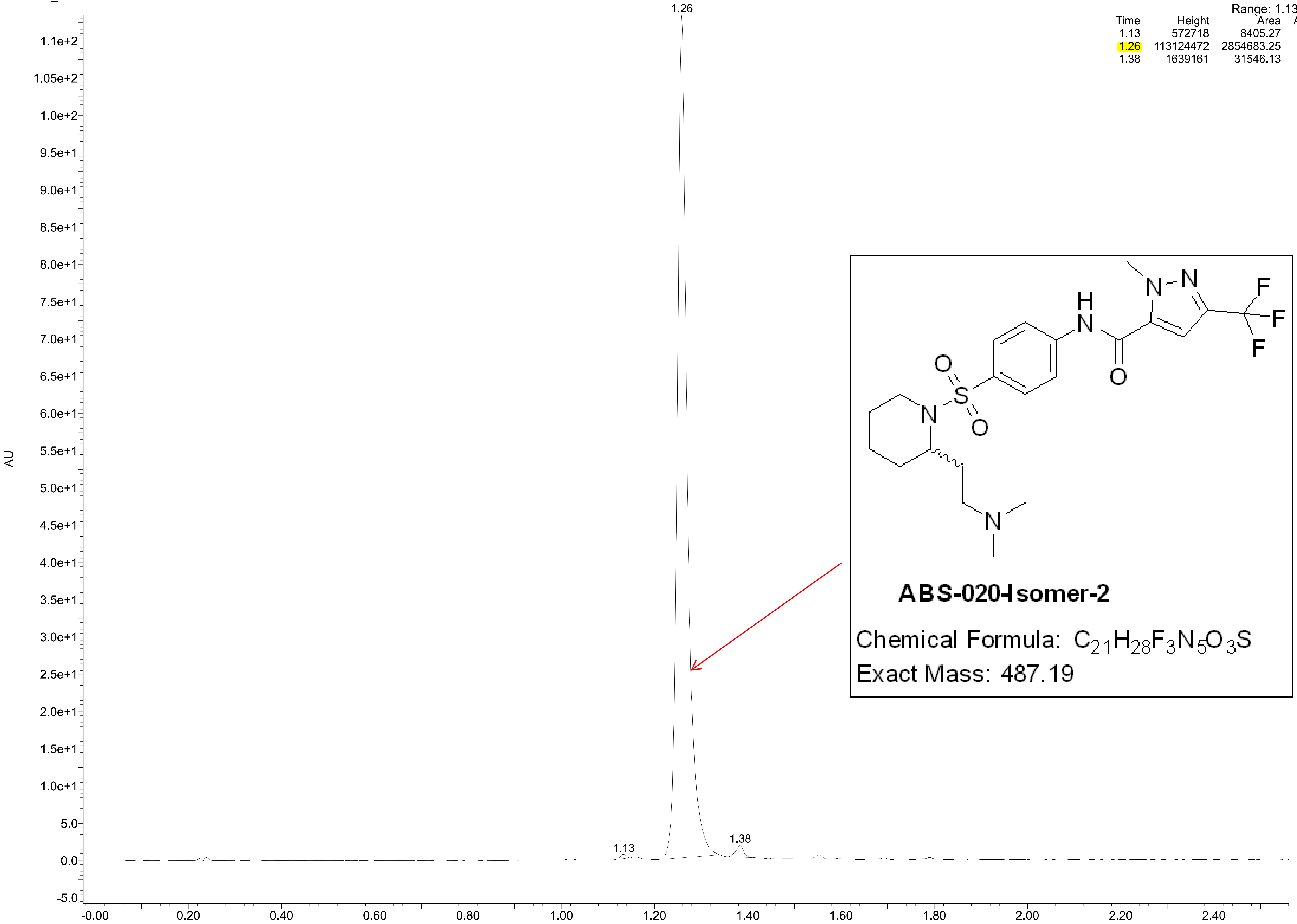

**ABS-020-Isomer-2**

Chemical Formula: $C_{21}H_{28}F_3N_5O_3S$
Exact Mass: 487.19

26102023_143A

1: Scan ES+
TIC
3.27e8

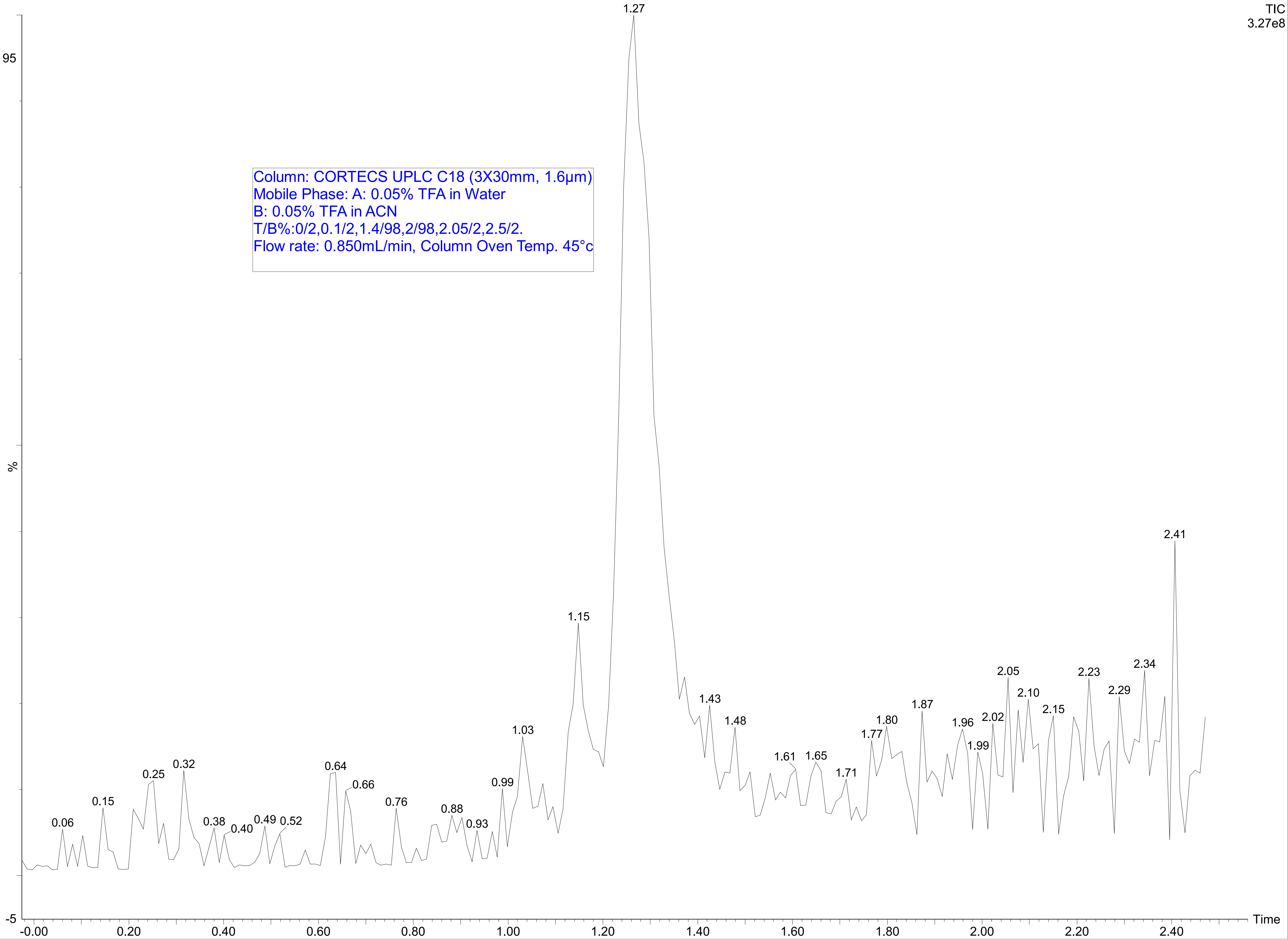

Column: CORTECS UPLC C18 (3X30mm, 1.6µm)
Mobile Phase: A: 0.05% TFA in Water
B: 0.05% TFA in ACN
T/B%:0/2,0.1/2,1.4/98,2/98,2.05/2,2.5/2.
Flow rate: 0.850mL/min, Column Oven Temp. 45°c

26102023_143A 134 (1.423)

1: Scan ES+
1.37e7

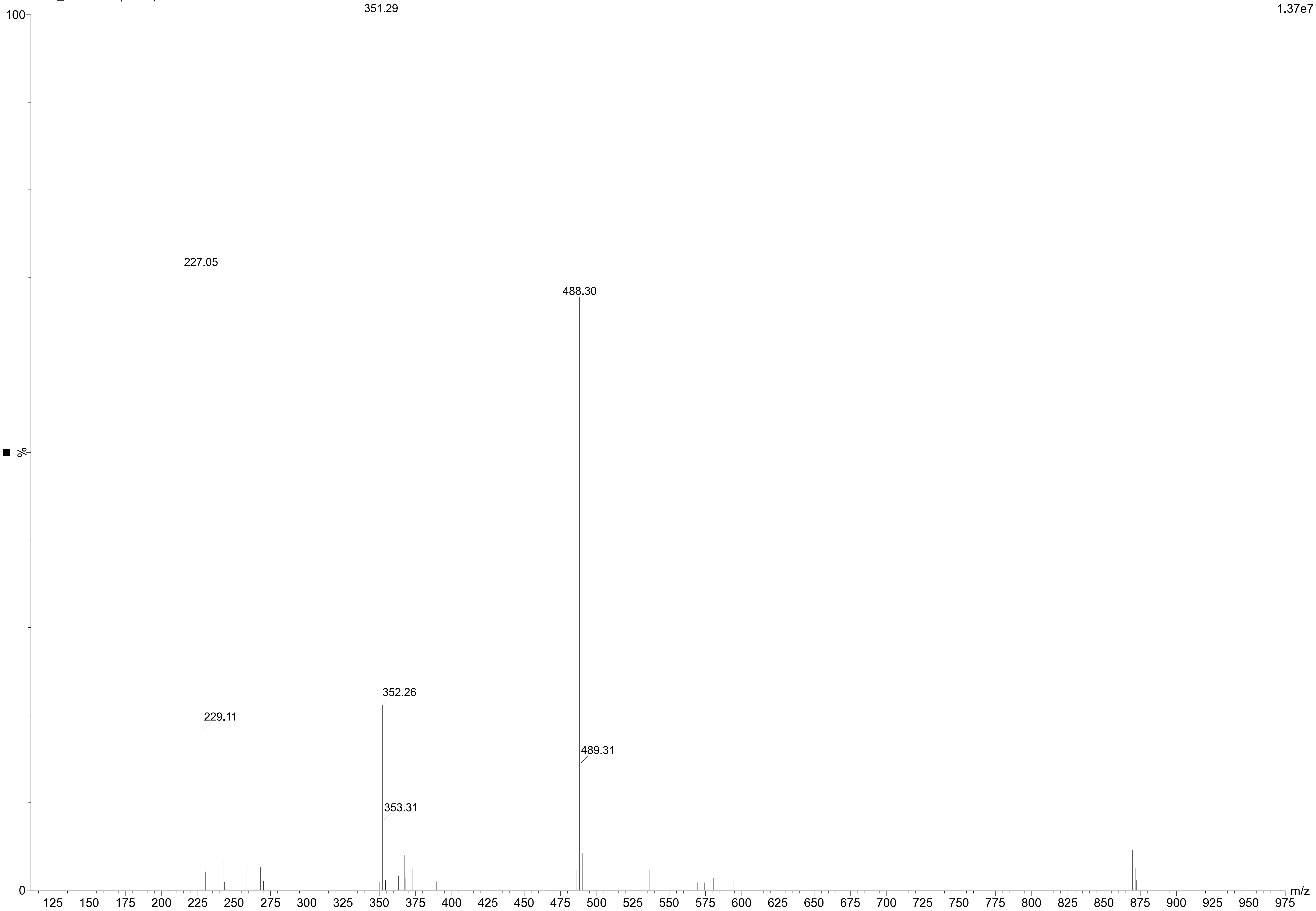

26102023_143A 120 (1.274)

1: Scan ES+
1.09e8

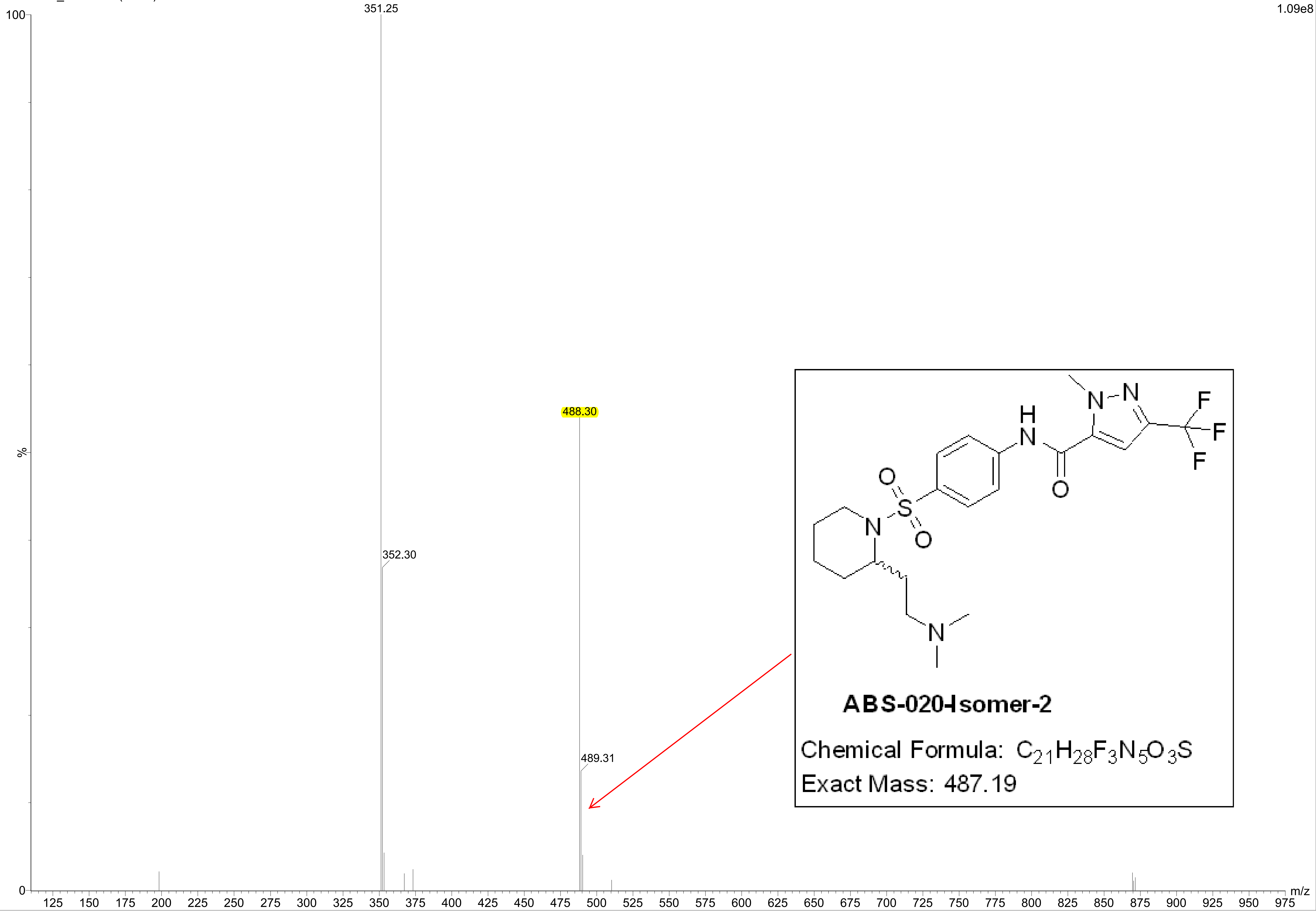

### SAI LIFE SCIENCE LTD

#### HPLC REPORT

Sample Name : 105604-001-068-ISOMER2
Sample Type : ATR
TRFNo : ATMEDU22023-460127

| | |
|---|---|
| Vial: | 1:F,8 |
| Injection #: | 1 |
| Injection Volume: | 0.80 ul |
| Run Time: | 11.0 Minutes |
| Date Acquired: | 26-10-2023 22:28:03 IST |
| Date Processed: | 27-10-2023 06:59:38 IST |

| | |
|---|---|
| Acquired By: | MCAnalyst |
| Sample Set Name: | 26102023 |
| Acq. Method Set: | Fa Bakerbond 11 min |
| Processing Method: | 003 |
| Channel Name: | PDA Max Plot 190.0 - 800.0 |
| Proc. Chnl. Descr.: | PDA Spectrum PDA MaxPlot |

Column: Bakerbond 1.8um C18 100 mm X 2.1 mm
Mobile Phase A: 0.05% FA in Water
Mobile Phase B: 0.05% FA in Acetonitrile
Colum Temperature: 40°C
Flow Rate: 0.5 mL/ min
Gradient: 0/5, 1/5, 6/95, 8.5/95, 8.8/5, 11/5
Diluent: ACN : Water
Instrument ID: AMC-UPLC-07

#### Auto-Scaled Chromatogram

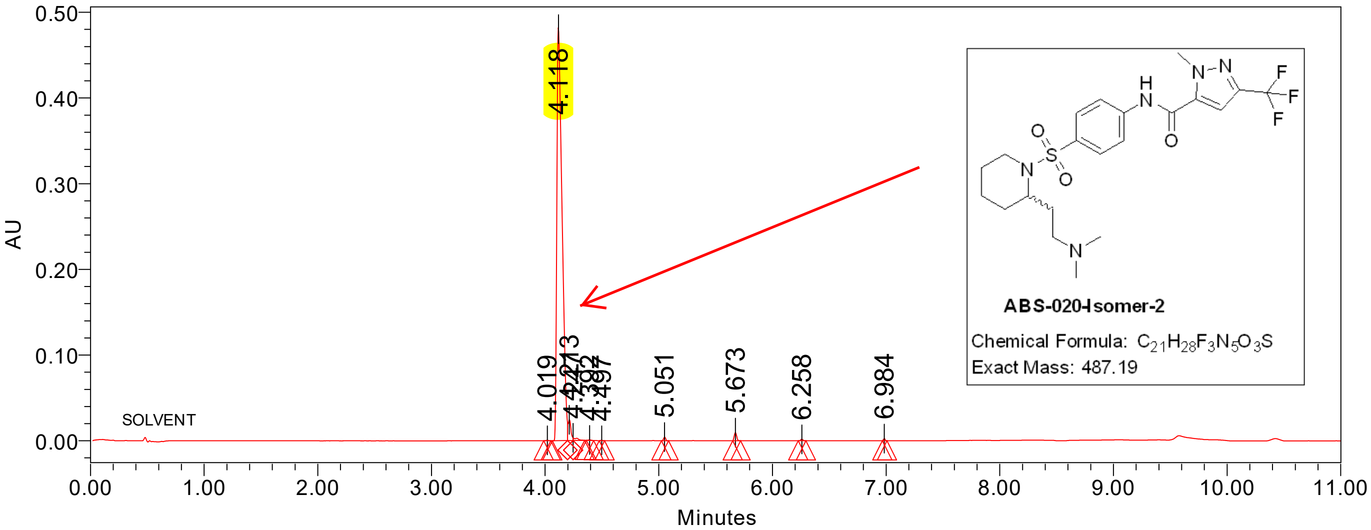

Peak Results

| | RT | Area (µV*sec) | % Area |
|---|---|---|---|
| 1 | 4.019 | 755 | 0.05 |
| 2 | 4.118 | 1559638 | 95.18 |
| 3 | 4.213 | 45159 | 2.76 |
| 4 | 4.247 | 7892 | 0.48 |
| 5 | 4.392 | 1110 | 0.07 |
| 6 | 4.497 | 540 | 0.03 |
| 7 | 5.051 | 5142 | 0.31 |
| 8 | 5.673 | 14031 | 0.86 |
| 9 | 6.258 | 2177 | 0.13 |

Peak Results

| | RT | Area<br>(µV*sec) | % Area |
|---|---|---|---|
| 10 | 6.984 | 2248 | 0.14 |

**D:\HPLC-01\DATA\2023\OCT-2023\27102023 A21.lcd**

Sai
make it better together

**Acquired by : GPS**
**Sample Name : 105604-001-068-ISOMER1**
**Sample ID : ATMEDU22023-460113**
**Vail # : 62**
**Injection Volume : 11 uL**
**Data File Name : 27102023 A21.lcd**
**Method File Name : CHIRAL-MET-B20%-1.0mL.lcm**
**Report File Name : Default.lcr**
**Data Acquired : 10/27/2023 21:02:47**
**Description : Column : CHIRALPAK IK (250 x 4.6mm, 5µm)**
**Mobile Phase A: 0.1% IPAMINE n HEXANE**
**Mobile Phase B: ETOH:MeOH(1:1)**
**A:B:80:20**
**FLOW:1.0 mL/min**
**COLUMN ID:M-ARD-CAL/OLD-028**
**PUR REF: 449350**

**105604-001-068-ISOMER1 D:\HPLC-01\DATA\2023\OCT-2023\27102023 A21.lcd**

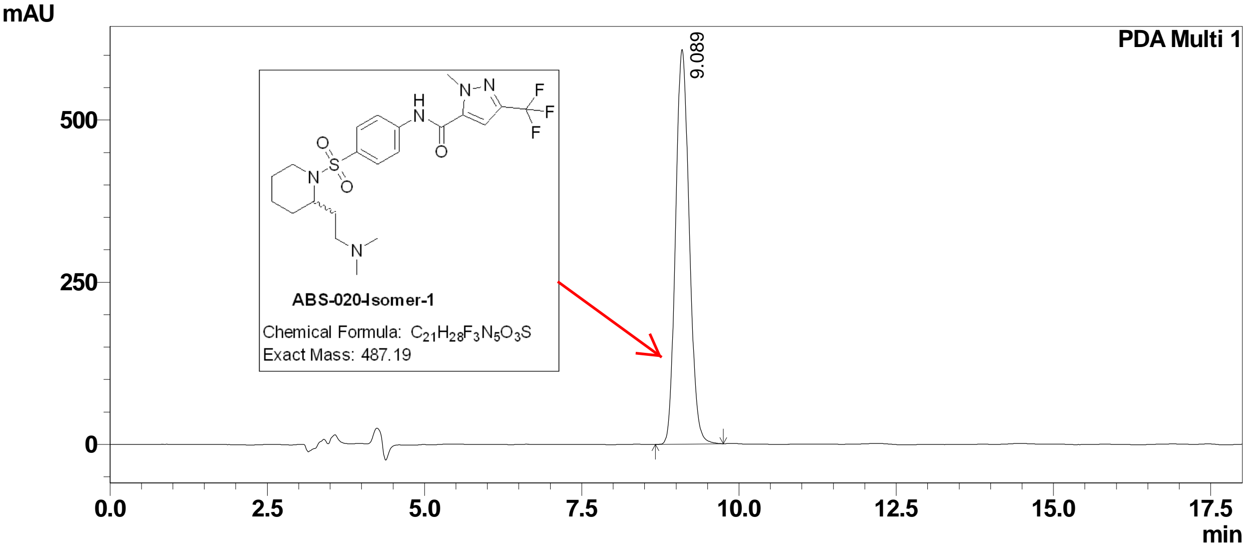

1 PDA Multi 1/280nm 4nm

**PeakTable**

**PDA Ch1 280nm 4nm**

| Peak# | Ret. Time | Area | Height | Area % |
| --- | --- | --- | --- | --- |
| 1 | 9.089 | 9212865 | 608402 | 100.000 |
| Total | | 9212865 | 608402 | 100.000 |

**D:\HPLC-01\DATA\2023\OCT-2023\27102023 A19.lcd**

**Acquired by : GPS**
**Sample Name : 105604-001-068-ISOMER2+1**
**Sample ID : ATMEDU22023-460128+460113**
**Vail # : 60**
**Injection Volume : 11 uL**
**Data File Name : 27102023 A19.lcd**
**Method File Name : CHIRAL-MET-B20%-1.0mL.lcm**
**Report File Name : Default.lcr**
**Data Acquired : 10/27/2023 20:11:41**
**Description : Column : CHIRALPAK IK (250 x 4.6mm, 5µm)**
**Mobile Phase A: 0.1% IPAMINE n HEXANE**
**Mobile Phase B: ETOH:MeOH(1:1)**
**A:B:80:20**
**FLOW:1.0 mL/min**
**COLUMN ID:M-ARD-CAL/OLD-028**
**PUR REF: 449350**

Sai
make it better together

**105604-001-068-ISOMER2+1 D:\HPLC-01\DATA\2023\OCT-2023\27102023 A19.lcd**

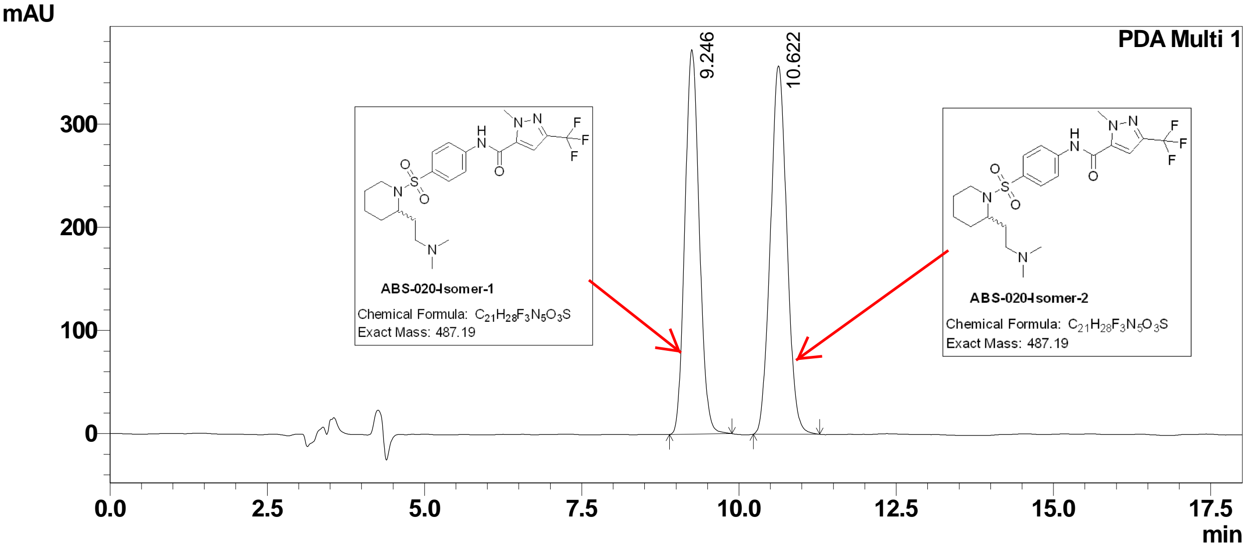

1 PDA Multi 1/280nm 4nm

**PeakTable**

**PDA Ch1 280nm 4nm**

| Peak# | Ret. Time | Area | Height | Area % |
| --- | --- | --- | --- | --- |
| 1 | 9.246 | 5921485 | 372802 | 47.660 |
| 2 | 10.622 | 6502947 | 356792 | 52.340 |
| Total | | 12424432 | 729595 | 100.000 |

**D:\HPLC-01\DATA\2023\OCT-2023\27102023 A20.lcd**

Sai
make it better together

**Acquired by : GPS**
**Sample Name : 105604-001-068-ISOMER2**
**Sample ID : ATMEDU22023-460128**
**Vail # : 61**
**Injection Volume : 11 uL**
**Data File Name : 27102023 A20.lcd**
**Method File Name : CHIRAL-MET-B20%-1.0mL.lcm**
**Report File Name : Default.lcr**
**Data Acquired : 10/27/2023 20:37:14**
**Description : Column : CHIRALPAK IK (250 x 4.6mm, 5µm)**
**Mobile Phase A:0.1% IPAMINE n HEXANE**
**Mobile Phase B: ETOH:MeOH(1:1)**
**A:B:80:20**
**FLOW:1.0 mL/min**
**COLUMN ID:M-ARD-CAL/OLD-028**
**PUR REF: 449350**

**105604-001-068-ISOMER2 D:\HPLC-01\DATA\2023\OCT-2023\27102023 A20.lcd**

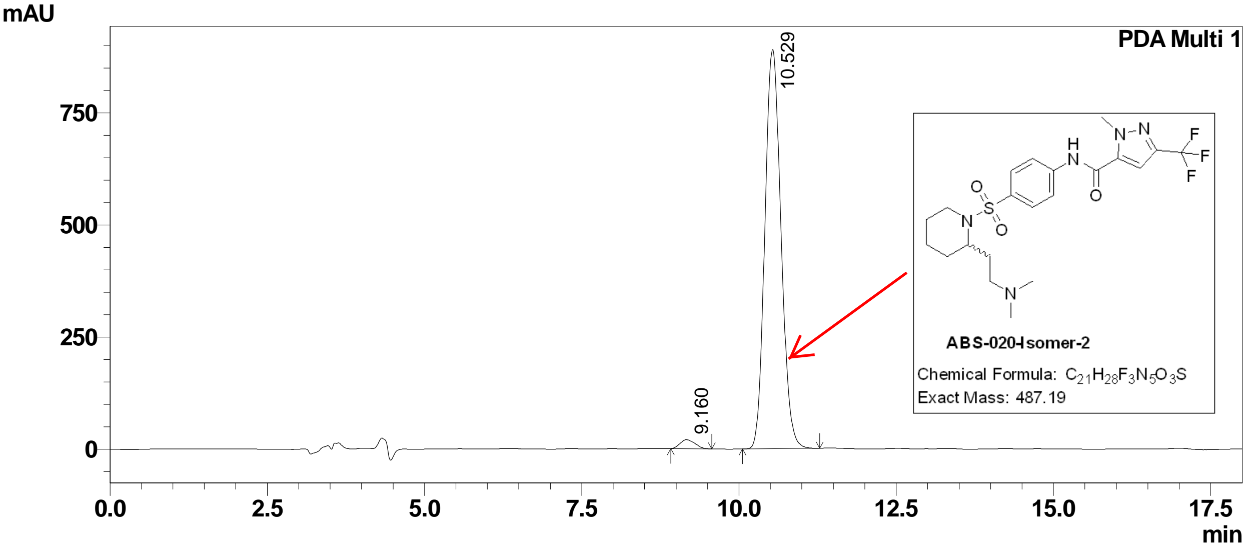

1 PDA Multi 1/280nm 4nm

**PeakTable**

**PDA Ch1 280nm 4nm**

| Peak# | Ret. Time | Area | Height | Area % |
|---|---|---|---|---|
| 1 | 9.160 | 329576 | 20006 | 2.030 |
| 2 | 10.529 | 15907481 | 890685 | 97.970 |
| Total | | 16237057 | 910690 | 100.000 |

105604-001-068-ISOMER1{ATMEDU22023-471386} IN DMSO-D6
FILE NO. BNM02311023BM076
BRUKER 400 MHz

Sai
Make it better together

**Current Data Parameters**

| | |
|---|---|
| NAME | BNM02311023BM076 |
| EXPNO | 1 |
| PROCNO | 1 |

**F2 - Acquisition Parameters**

| | | |
|---|---|---|
| Date_ | 20231031 | |
| Time | 17.40 | h |
| INSTRUM | Avance Neo | |
| PROBHD | Z163739_0172 ( | |
| PULPROG | zg30 | |
| TD | 32668 | |
| SOLVENT | DMSO | |
| NS | 48 | |
| DS | 2 | |
| SWH | 8196.722 | Hz |
| FIDRES | 0.501820 | Hz |
| AQ | 1.9927480 | sec |
| RG | 101 | |
| DW | 61.000 | usec |
| DE | 13.89 | usec |
| TE | 300.2 | K |
| D1 | 2.00000000 | sec |
| TD0 | 1 | |
| SFO1 | 400.3024719 | MHz |
| NUC1 | 1H | |
| P0 | 2.67 | usec |
| P1 | 8.00 | usec |
| PLW1 | 22.38100052 | W |

**F2 - Processing parameters**

| | | |
|---|---|---|
| SI | 65536 | |
| SF | 400.3000027 | MHz |
| WDW | EM | |
| SSB | 0 | |
| LB | 0.30 | Hz |
| GB | 0 | |
| PC | 1.00 | |

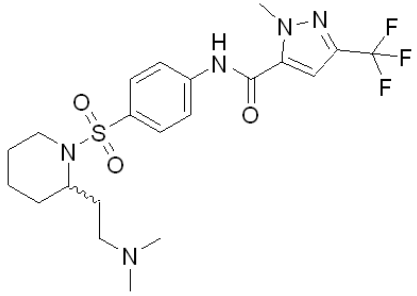

**ABS-020-Isomer-1**

Chemical Formula: $C_{21}H_{28}F_3N_5O_3S$
Exact Mass: 487.19

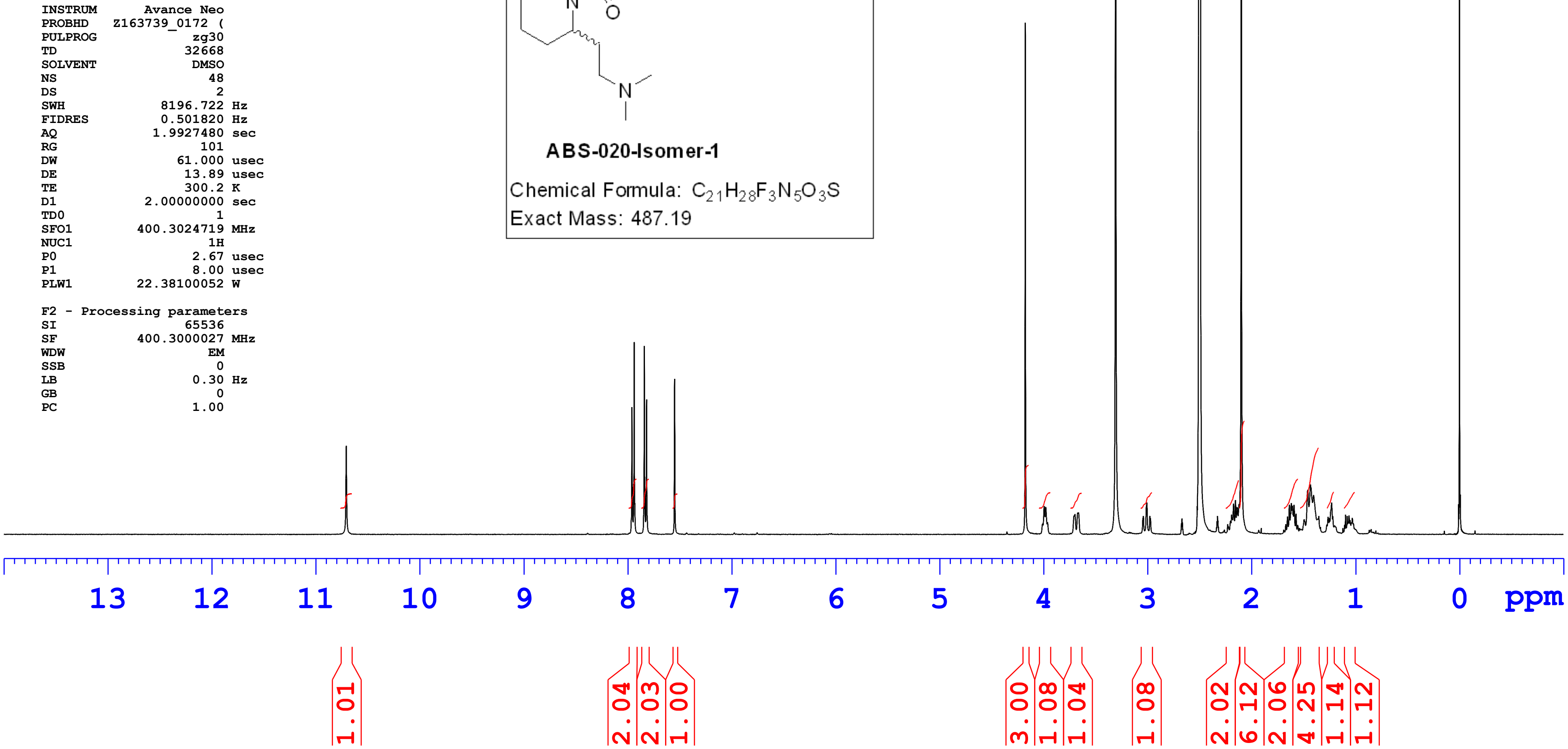

105604-001-068-ISOMER1{ATMEDU22025-654280} IN DMSO-d6
C13
FILE NO: 171025BM098-654280
BRUKER 400MHZ
AMC-NMR-09

Sai Make it better together

Current Data Parameters

| | |
|---|---|
| NAME | 171025BM098-654280 |
| EXPNO | 13 |
| PROCNO | 1 |

F2 - Acquisition Parameters

| | |
|---|---|
| Date_ | 20251019 |
| Time | 15.38 |
| INSTRUM | Avance |
| PROBHD | Z163739_1187 |
| PULPROG | zgpg30 |
| TD | 65536 |
| SOLVENT | DMSO |
| NS | 5000 |
| DS | 4 |
| SWH | 23809.524 |
| FIDRES | 0.726609 |
| AQ | 1.3762560 |
| RG | 101 |
| DW | 0.000 |
| DE | 6.50 |
| TE | 298.2 |
| D1 | 2.00000000 |
| D11 | 0.03000000 |
| TD0 | 1 |
| SFO1 | 100.6731249 |
| NUC1 | 13C |
| P0 | 2.67 |
| P1 | 8.00 |
| PLW1 | 104.70000000 |
| SFO2 | 400.3316013 |
| NUC2 | 1H |
| CPDPRG2 | waltz65 |
| PCPD2 | 90.00 |
| PLW2 | 24.17200000 |
| PLW12 | 0.19099000 |
| PLW13 | 0.09606600 |

F2 - Processing parameters

| | |
|---|---|
| SI | 32768 |
| SF | 100.6631090 MHz |
| WDW | EM |
| SSB | 0 |
| LB | 2.00 Hz |
| GB | 0 |
| PC | 1.40 |

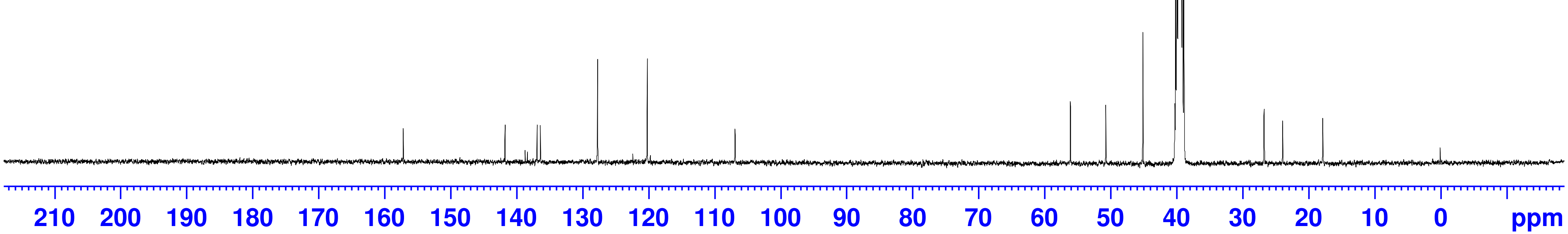

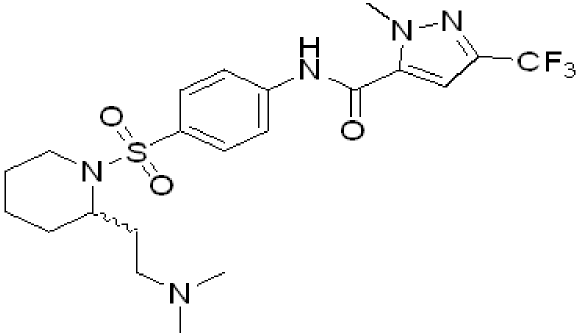

**ABS-020-Isomer-1**

Chemical Formula: $C_{21}H_{28}F_3N_5O_3S$
Exact Mass: 487.19

105604-001-068-ISOMER1 #750-769 RT: 1.31-1.34 AV: 5 NL: 2.82E7
T: FTMS + c ESI Full ms [100.0000-800.0000]

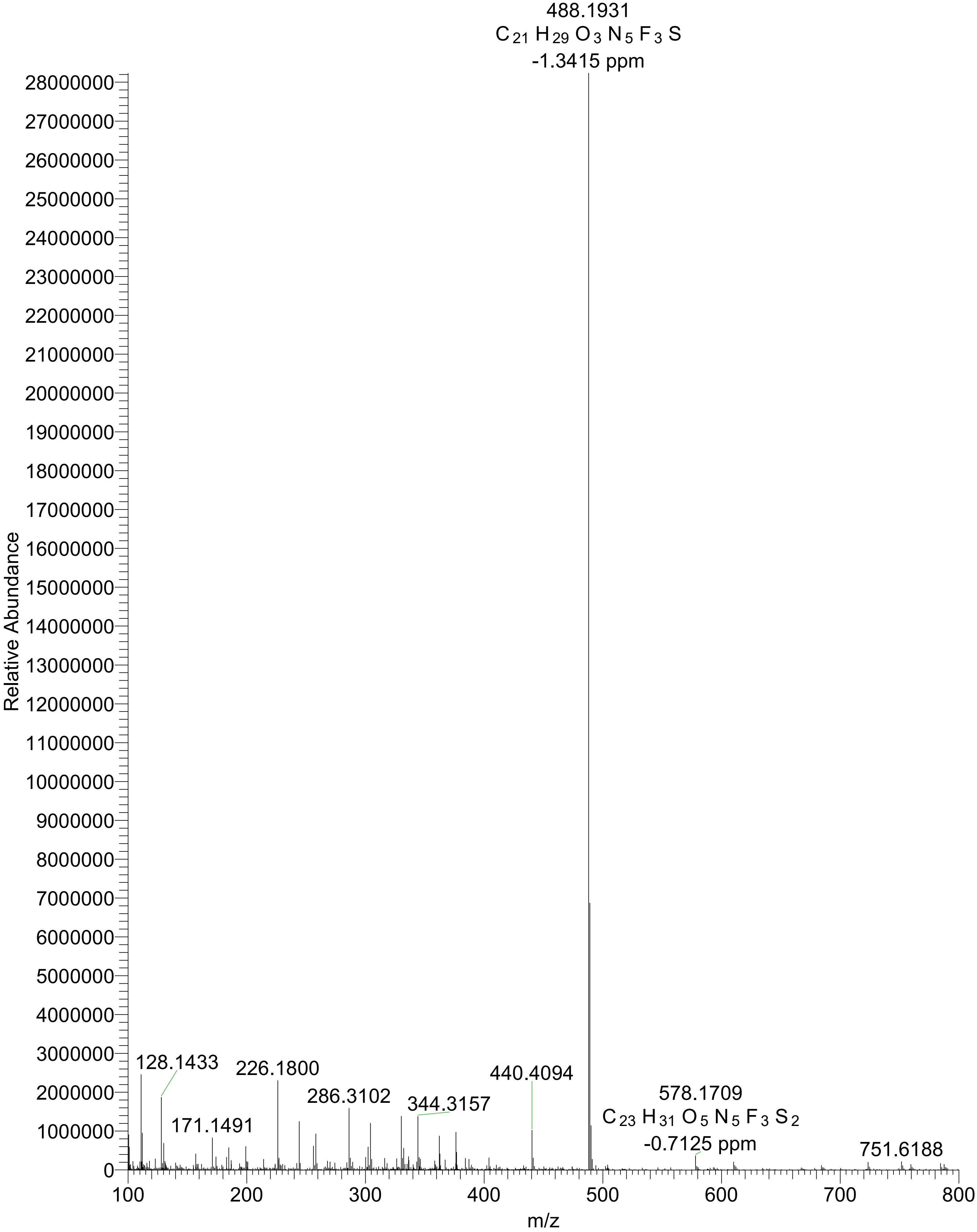

105604-001-068-ISOMER1 #750-769 RT: 1.31-1.34 AV: 5 NL: 2.82E7
T: FTMS + c ESI Full ms [100.0000-800.0000]

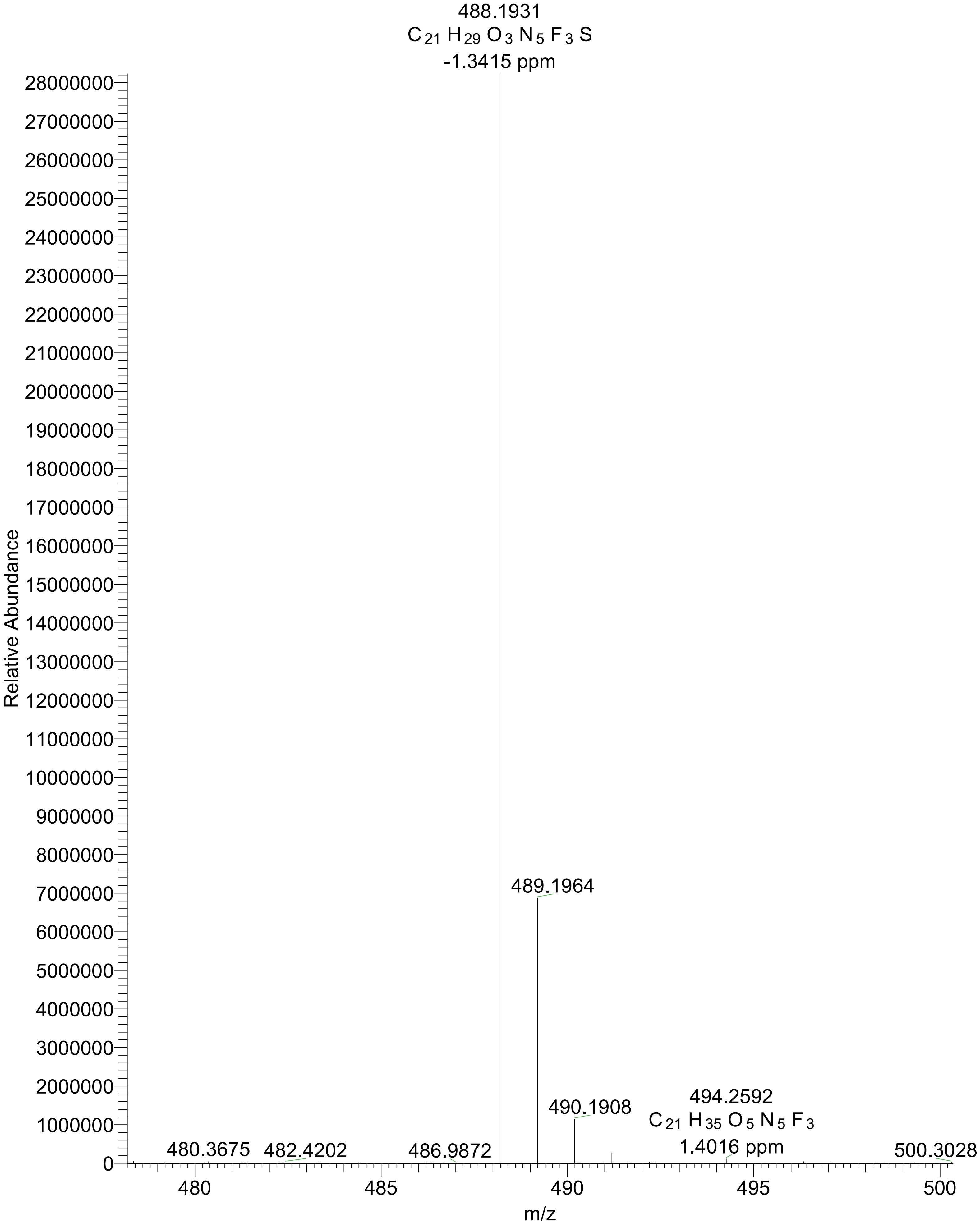

### Sai Life Sciences Limited

Sai
make it better together

### LCMS REPORT

Acquired By :System Administrator
Instrument ID : AMC-LCMS-13
Date Acquired : 10/26/2023 9:17:16 PM
Sample ID : 105604-001-068-ISOMER1
AR Number :ATMEDU22023-460114
Method Filename : Formic Acid_3.7 ROUTINE_1.0mL.lcm

Method Details:
Column: X-Select CSH C18, (50mm*3.0mm,2.5µ)
Mobile Phase A: 0.05% Formic Acid in Water
Mobile Phase B: 0.05% Formic Acid in Acetonitrile
Flow rate: 1.0mL/min.
Column temperature: 40°C
Gradient Program (B%) :0.0/2, 0.3/2,2.0/98, 2.8/98, 3.0/2,3.7/2.

D:\AMC-LCMS-13\2023\data\OCT\26\113.lcd

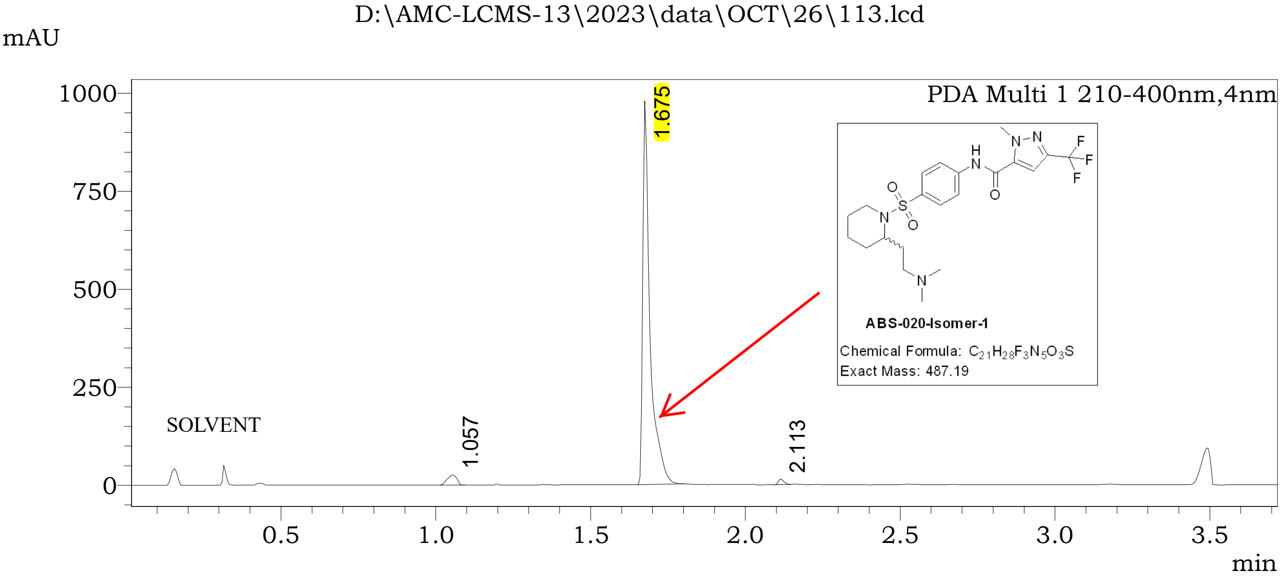

MS Chromatogram

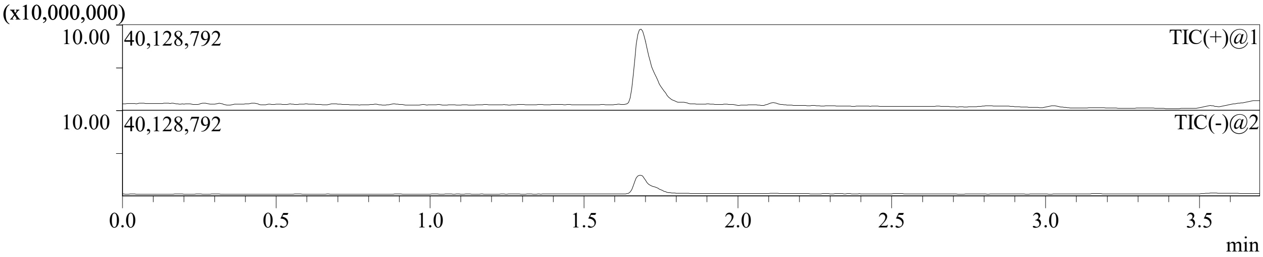

MS Spectrum
Ret. Time: 1.057 Base Peak: 483.2(28983) Polarity: Negative segment: 1 Event: 2

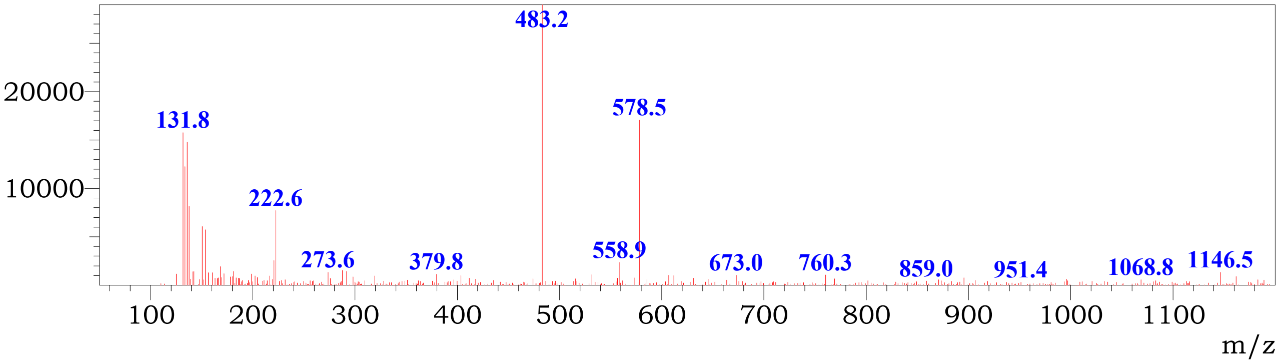

Ret. Time: 1.695 Base Peak: 488.4(23799192) Polarity: Positive segment: 1 Event: 1

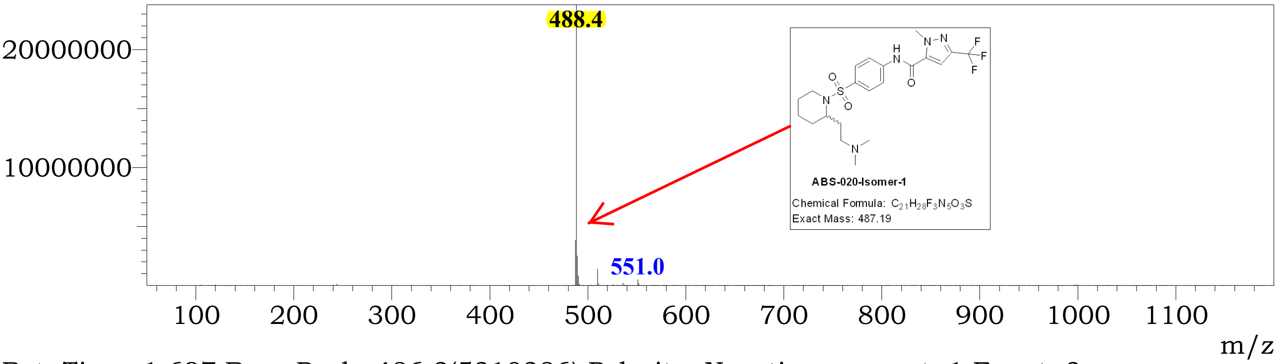

Ret. Time: 1.697 Base Peak: 486.2(5210286) Polarity: Negative segment: 1 Event: 2

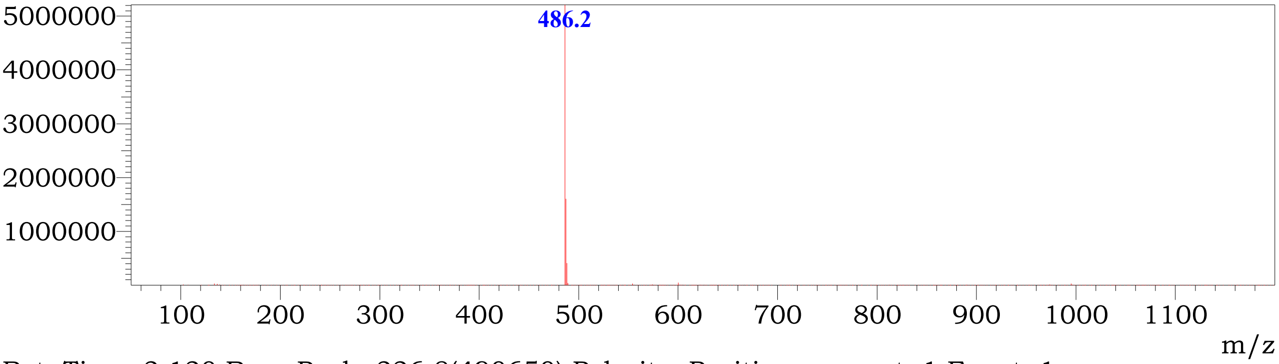

Ret. Time: 2.120 Base Peak: 226.8(490650) Polarity: Positive segment: 1 Event: 1

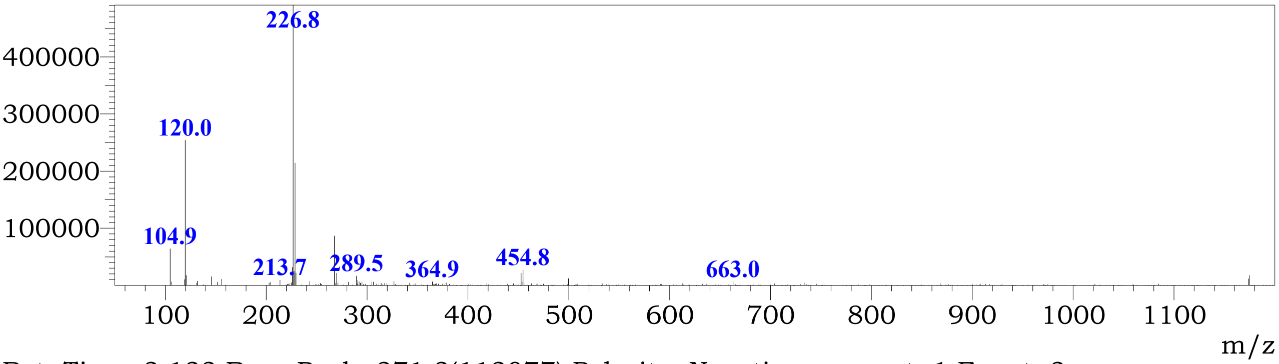

Ret. Time: 2.122 Base Peak: 271.2(112077) Polarity: Negative segment: 1 Event: 2

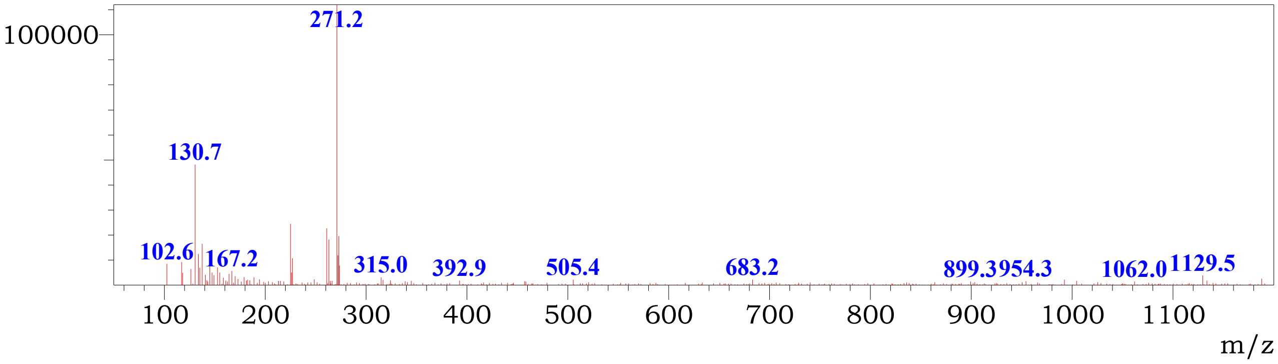

Peak Table

PDA Ch1 210-400nm

| Peak# | Ret. Time | Area | Area% |
| --- | --- | --- | --- |
| 1 | 1.06 | 53790 | 3.26 |
| 2 | 1.68 | 1579660 | 95.71 |
| 3 | 2.12 | 17170 | 1.04 |
| Total | | 1650619 | 100.00 |

### SAI LIFE SCIENCE LTD

#### HPLC REPORT

Sample Name :- 105604-001-068-ISOMER1
Sample Type : ATR
TRFNo : ATMEDU22023-460112
Vial: 1:F,7
Injection #: 1
Injection Volume: 0.80 ul
Run Time: 11.0 Minutes
Date Acquired: 26-10-2023 22:16:03 IST
Date Processed: 26-10-2023 22:29:23 IST

Acquired By: MCAnalyst
Sample Set Name: 26102023
Acq. Method Set: Fa Bakerbond 11 min
Processing Method: 26102023
Channel Name: PDA Max Plot 190.0 - 800.0
Proc. Chnl. Descr.: PDA Spectrum PDA MaxPlot

Column: Bakerbond 1.8um C18 100 mm X 2.1 mm
Mobile Phase A: 0.05% FA in Water
Mobile Phase B: 0.05% FA in Acetonitrile
Colum Temperature: 40°C
Flow Rate: 0.5 mL/ min
Gradient: 0/5, 1/5, 6/95, 8.5/95, 8.8/5, 11/5
Diluent: ACN : Water
Instrument ID: AMC-UPLC-07

##### Auto-Scaled Chromatogram

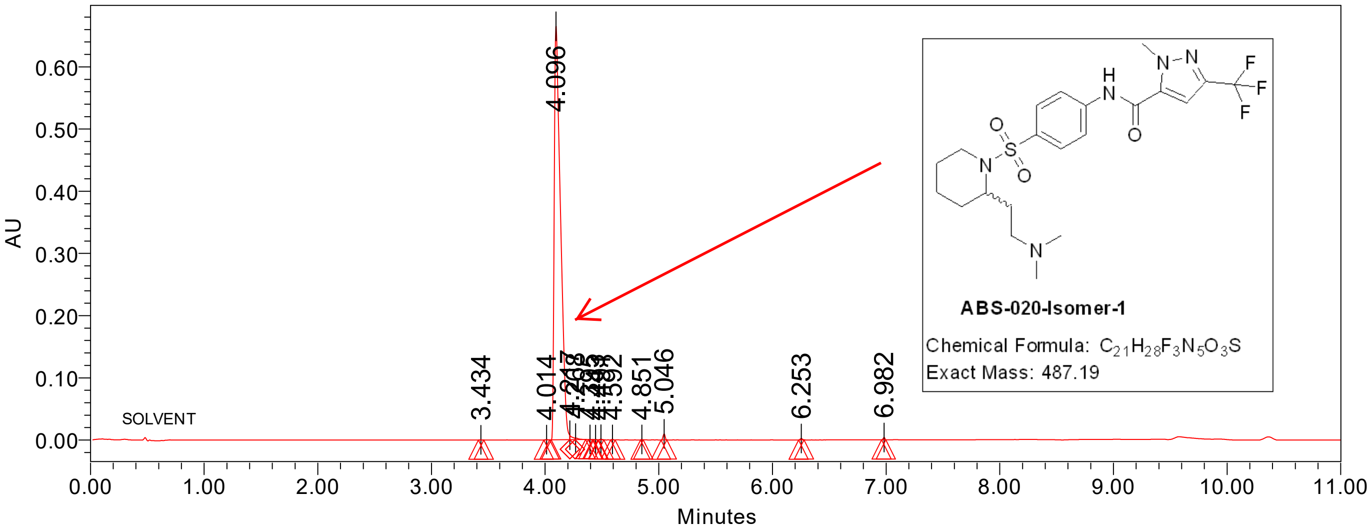

Peak Results

| | RT | Area (µV*sec) | % Area |
|---|---|---|---|
| 1 | 3.434 | 270 | 0.01 |
| 2 | 4.014 | 697 | 0.03 |
| 3 | 4.096 | 2573241 | 98.46 |
| 4 | 4.217 | 11308 | 0.43 |
| 5 | 4.268 | 5262 | 0.20 |
| 6 | 4.395 | 198 | 0.01 |
| 7 | 4.443 | 303 | 0.01 |
| 8 | 4.491 | 1283 | 0.05 |
| 9 | 4.592 | 864 | 0.03 |

Peak Results

| | RT | Area<br>(µV*sec) | % Area |
|---|---|---|---|
| 10 | 4.851 | 635 | 0.02 |
| 11 | 5.046 | 12203 | 0.47 |
| 12 | 6.253 | 3099 | 0.12 |
| 13 | 6.982 | 4164 | 0.16 |

**D:\HPLC-01\DATA\2023\OCT-2023\27102023 A21.lcd**

Sai
make it better together

**Acquired by : GPS**
**Sample Name : 105604-001-068-ISOMER1**
**Sample ID : ATMEDU22023-460113**
**Vail # : 62**
**Injection Volume : 11 uL**
**Data File Name : 27102023 A21.lcd**
**Method File Name : CHIRAL-MET-B20%-1.0mL.lcm**
**Report File Name : Default.lcr**
**Data Acquired : 10/27/2023 21:02:47**
**Description : Column : CHIRALPAK IK (250 x 4.6mm, 5µm)**
**Mobile Phase A: 0.1% IPAMINE n HEXANE**
**Mobile Phase B: ETOH:MeOH(1:1)**
**A:B:80:20**
**FLOW:1.0 mL/min**
**COLUMN ID:M-ARD-CAL/OLD-028**
**PUR REF: 449350**

**105604-001-068-ISOMER1 D:\HPLC-01\DATA\2023\OCT-2023\27102023 A21.lcd**

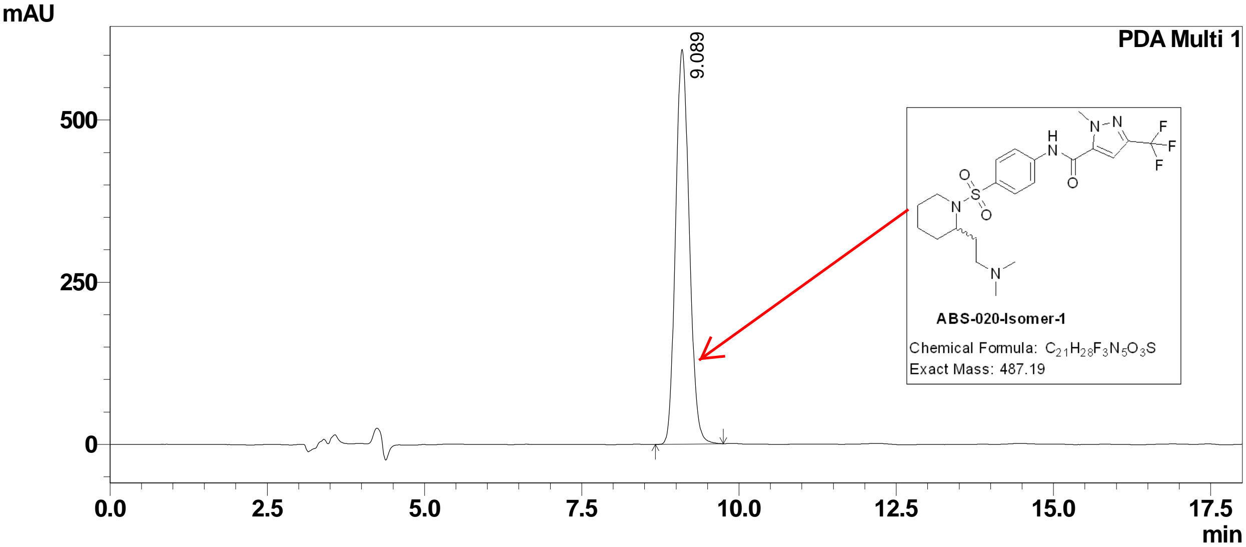

1 PDA Multi 1/280nm 4nm

**PeakTable**

**PDA Ch1 280nm 4nm**

| Peak# | Ret. Time | Area | Height | Area % |
| --- | --- | --- | --- | --- |
| 1 | 9.089 | 9212865 | 608402 | 100.000 |
| Total | | 9212865 | 608402 | 100.000 |

### D:\HPLC-01\DATA\2023\OCT-2023\27102023  A19.lcd

Sai
make it better together

**Acquired by : GPS**
**Sample Name : 105604-001-068-ISOMER2+1**
**Sample ID : ATMEDU22023-460128+460113**
**Vail # : 60**
**Injection Volume : 11 uL**
**Data File Name : 27102023  A19.lcd**
**Method File Name : CHIRAL-MET-B20%-1.0mL.lcm**
**Report File Name : Default.lcr**
**Data Acquired : 10/27/2023  20:11:41**
**Description : Column : CHIRALPAK IK (250 x 4.6mm, 5µm)**
**Mobile Phase A: 0.1% IPAMINE n HEXANE**
**Mobile Phase B: ETOH:MeOH(1:1)**
**A:B:80:20**
**FLOW:1.0 mL/min**
**COLUMN ID:M-ARD-CAL/OLD-028**
**PUR REF: 449350**

**105604-001-068-ISOMER2+1 D:\HPLC-01\DATA\2023\OCT-2023\27102023  A19.lcd**

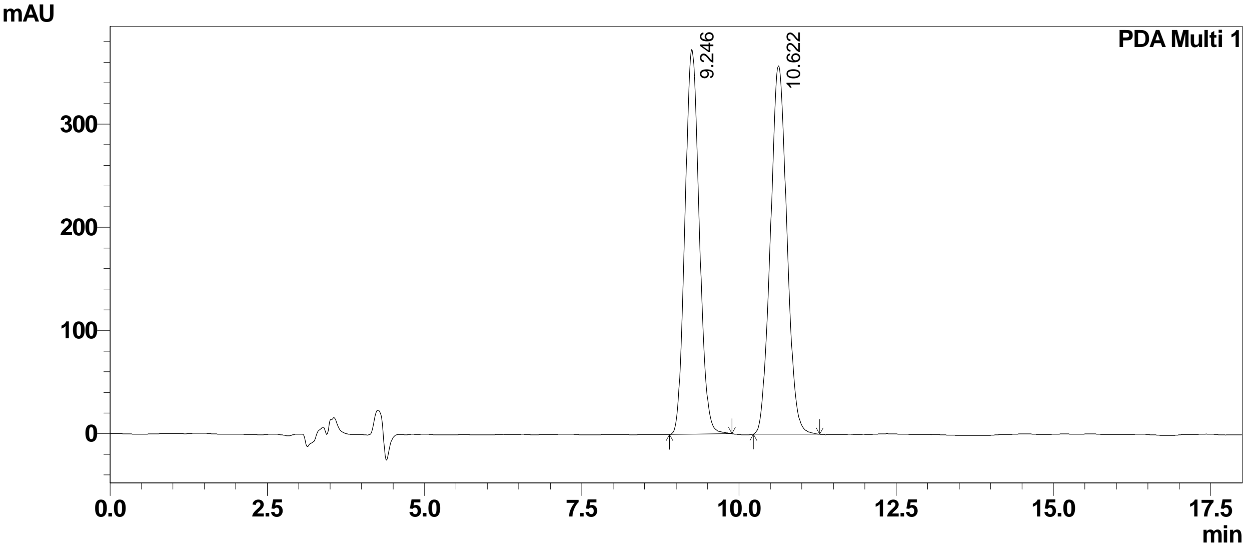

1 PDA Multi 1/280nm 4nm

#### PeakTable

**PDA Ch1 280nm 4nm**

| Peak# | Ret. Time | Area | Height | Area % |
|---:|---:|---:|---:|---:|
| 1 | 9.246 | 5921485 | 372802 | 47.660 |
| 2 | 10.622 | 6502947 | 356792 | 52.340 |
| Total | | 12424432 | 729595 | 100.000 |

**D:\HPLC-01\DATA\2023\OCT-2023\27102023 A20.lcd**

Sai
make it better together

**Acquired by : GPS**
**Sample Name : 105604-001-068-ISOMER2**
**Sample ID : ATMEDU22023-460128**
**Vail # : 61**
**Injection Volume : 11 uL**
**Data File Name : 27102023 A20.lcd**
**Method File Name : CHIRAL-MET-B20%-1.0mL.lcm**
**Report File Name : Default.lcr**
**Data Acquired : 10/27/2023 20:37:14**
**Description : Column : CHIRALPAK IK (250 x 4.6mm, 5µm)**
**Mobile Phase A:0.1% IPAMINE n HEXANE**
**Mobile Phase B: ETOH:MeOH(1:1)**
**A:B:80:20**
**FLOW:1.0 mL/min**
**COLUMN ID:M-ARD-CAL/OLD-028**
**PUR REF: 449350**

**105604-001-068-ISOMER2 D:\HPLC-01\DATA\2023\OCT-2023\27102023 A20.lcd**

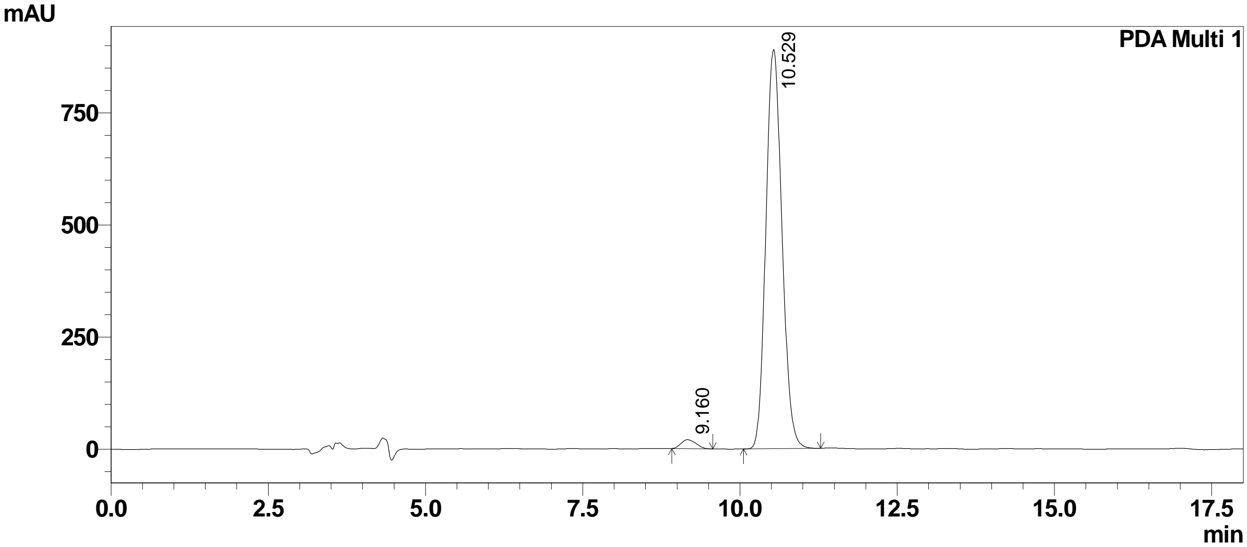

1 PDA Multi 1/280nm 4nm

**PeakTable**

**PDA Ch1 280nm 4nm**

| Peak# | Ret. Time | Area | Height | Area % |
| --- | --- | --- | --- | --- |
| 1 | 9.160 | 329576 | 20006 | 2.030 |
| 2 | 10.529 | 15907481 | 890685 | 97.970 |
| Total | | 16237057 | 910690 | 100.000 |

105604-001-064-ISOMER2{ATMEDU22025-648517}<br>
1H IN DMSO-d6<br>
FILE NO.161025BM140-648517<br>
BRUKER 400 MHz<br>
AMC-NMR-008

Sai Make it better together

Current Data Parameters

| | |
|---|---|
| NAME | 161025BM140-648517 |
| EXPNO | 200 |
| PROCNO | 1 |

F2 - Acquisition Parameters

| | | |
|---|---|---|
| Date_ | 20251017 | |
| Time | 4.29 | |
| INSTRUM | Avance Neo | |
| PROBHD | Z163739_1157 | |
| PULPROG | zg30 | |
| TD | 65536 | |
| SOLVENT | DMSO | |
| NS | 16 | |
| DS | 2 | |
| SWH | 8196.721 | |
| FIDRES | 0.250144 | |
| AQ | 3.9976960 | |
| RG | 101 | |
| DW | 61.000 | |
| DE | 13.89 | usec |
| TE | 298.2 | K |
| D1 | 1.00000000 | |
| TD0 | 1 | |
| SFO1 | 400.2324714 | MHz |
| NUC1 | 1H | |
| P0 | 2.67 | |
| P1 | 8.00 | |
| PLW1 | 21.11700058 | |

F2 - Processing parameters

| | | |
|---|---|---|
| SI | 65536 | |
| SF | 400.2300030 | MHz |
| WDW | EM | |
| SSB | 0 | |
| LB | 0.30 | Hz |
| GB | 0 | |
| PC | 1.00 | |

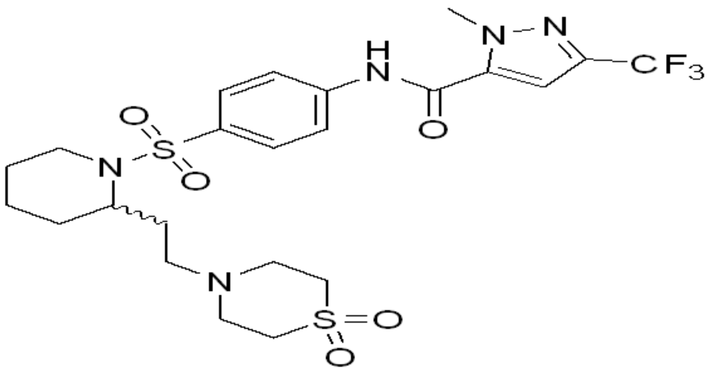

**ABS-026-Isomer-2**

Chemical Formula: $C_{23}H_{30}F_3N_5O_5S_2$

Exact Mass: 577.16

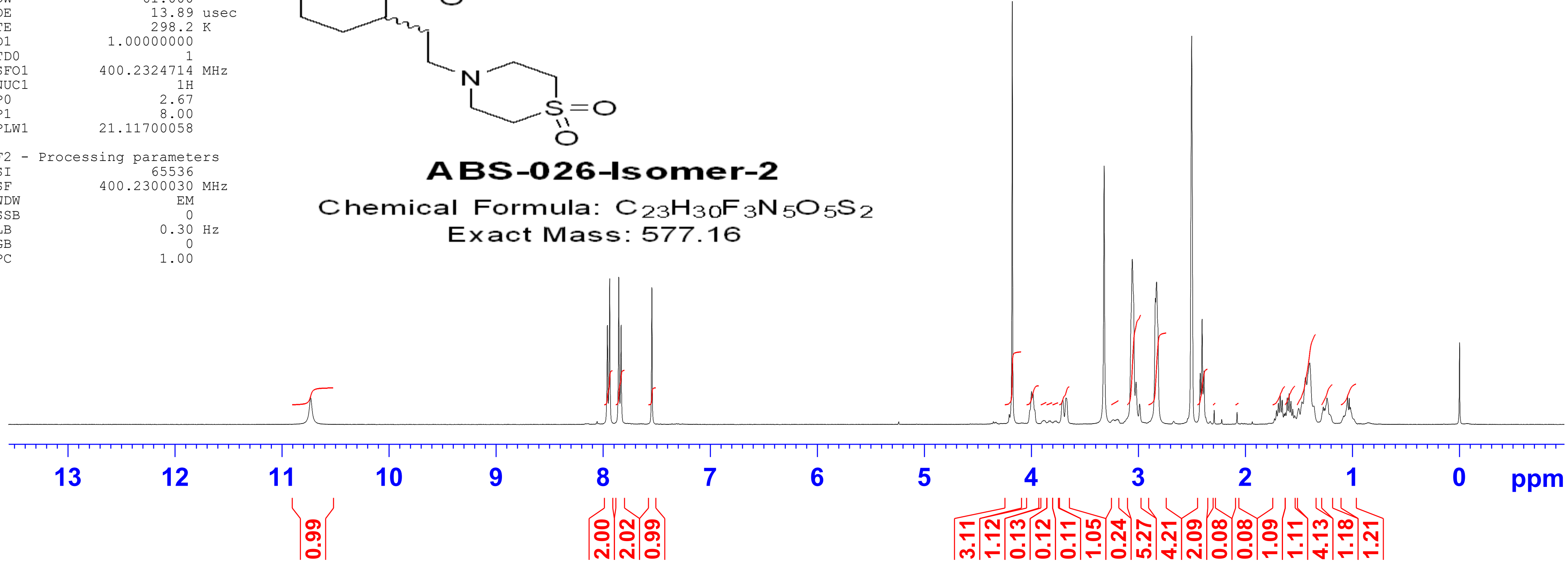

105604-001-064-ISOMER2{ATMEDU22025-648517} IN DMSO-d6
C13 DMSO-d6
FILE NO: 171025BM093-648517
BRUKER 400MHZ
AMC-NMR-09

Sai Make it better together

Current Data Parameters

| | |
|---|---|
| NAME | 171025BM093-648517 |
| EXPNO | 10 |
| PROCNO | 1 |

F2 - Acquisition Parameters

| | |
|---|---|
| Date_ | 20251018 |
| Time | 5.42 |
| INSTRUM | Avance |
| PROBHD | Z163739_1187 |
| PULPROG | zgpg30 |
| TD | 65536 |
| SOLVENT | DMSO |
| NS | 6000 |
| DS | 4 |
| SWH | 23809.524 |
| FIDRES | 0.726609 |
| AQ | 1.3762560 |
| RG | 101 |
| DW | 0.000 |
| DE | 6.50 |
| TE | 298.2 |
| D1 | 2.00000000 |
| D11 | 0.03000000 |
| TD0 | 1 |
| SFO1 | 100.6731249 |
| NUC1 | 13C |
| P0 | 2.67 |
| P1 | 8.00 |
| PLW1 | 104.70000000 |
| SFO2 | 400.3316013 |
| NUC2 | 1H |
| CPDPRG2 | waltz65 |
| PCPD2 | 90.00 |
| PLW2 | 24.17200000 |
| PLW12 | 0.19099000 |
| PLW13 | 0.09606600 |

F2 - Processing parameters

| | | |
|---|---|---|
| SI | 32768 | |
| SF | 100.6631086 | MHz |
| WDW | EM | |
| SSB | 0 | |
| LB | 2.00 | Hz |
| GB | 0 | |
| PC | 1.40 | |

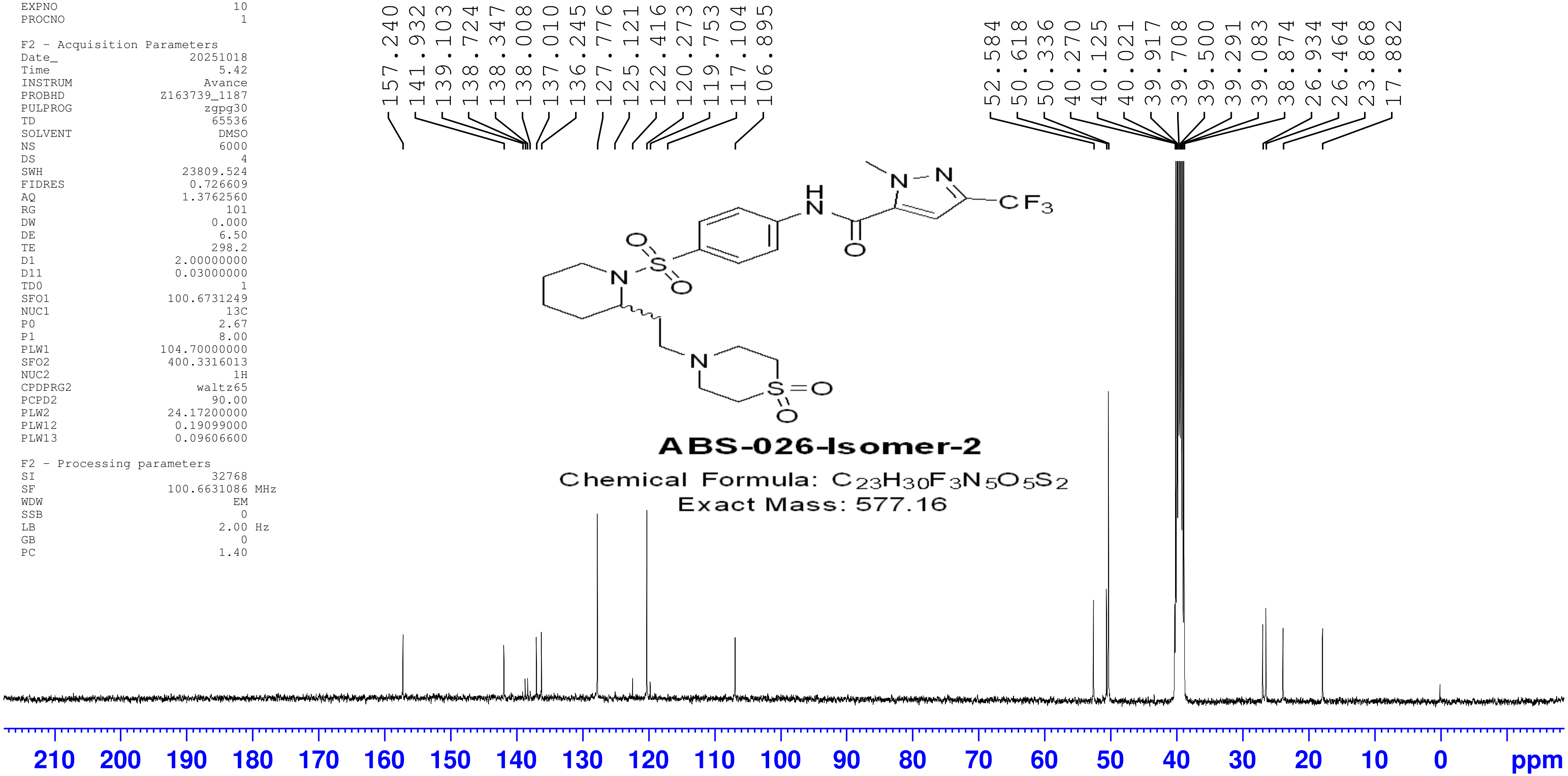

**ABS-026-Isomer-2**

Chemical Formula: $C_{23}H_{30}F_3N_5O_5S_2$

Exact Mass: 577.16

105604-001-064-ISOMER2 #754-773 RT: 1.31-1.34 AV: 5 NL: 6.09E8
T: FTMS + c ESI Full ms [100.0000-800.0000]

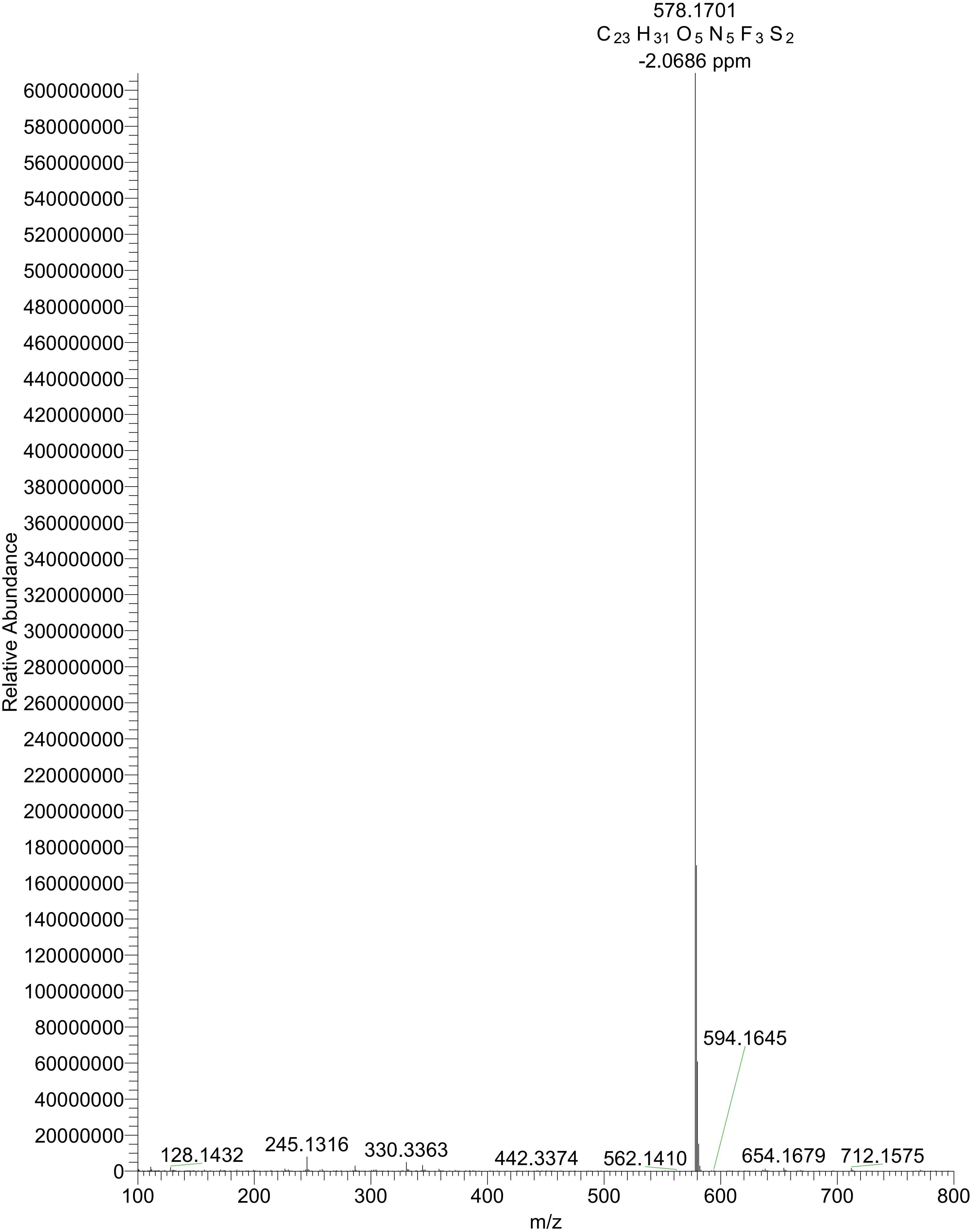

105604-001-064-ISOMER2 #754-773 RT: 1.31-1.34 AV: 5 NL: 6.09E8
T: FTMS + c ESI Full ms [100.0000-800.0000]

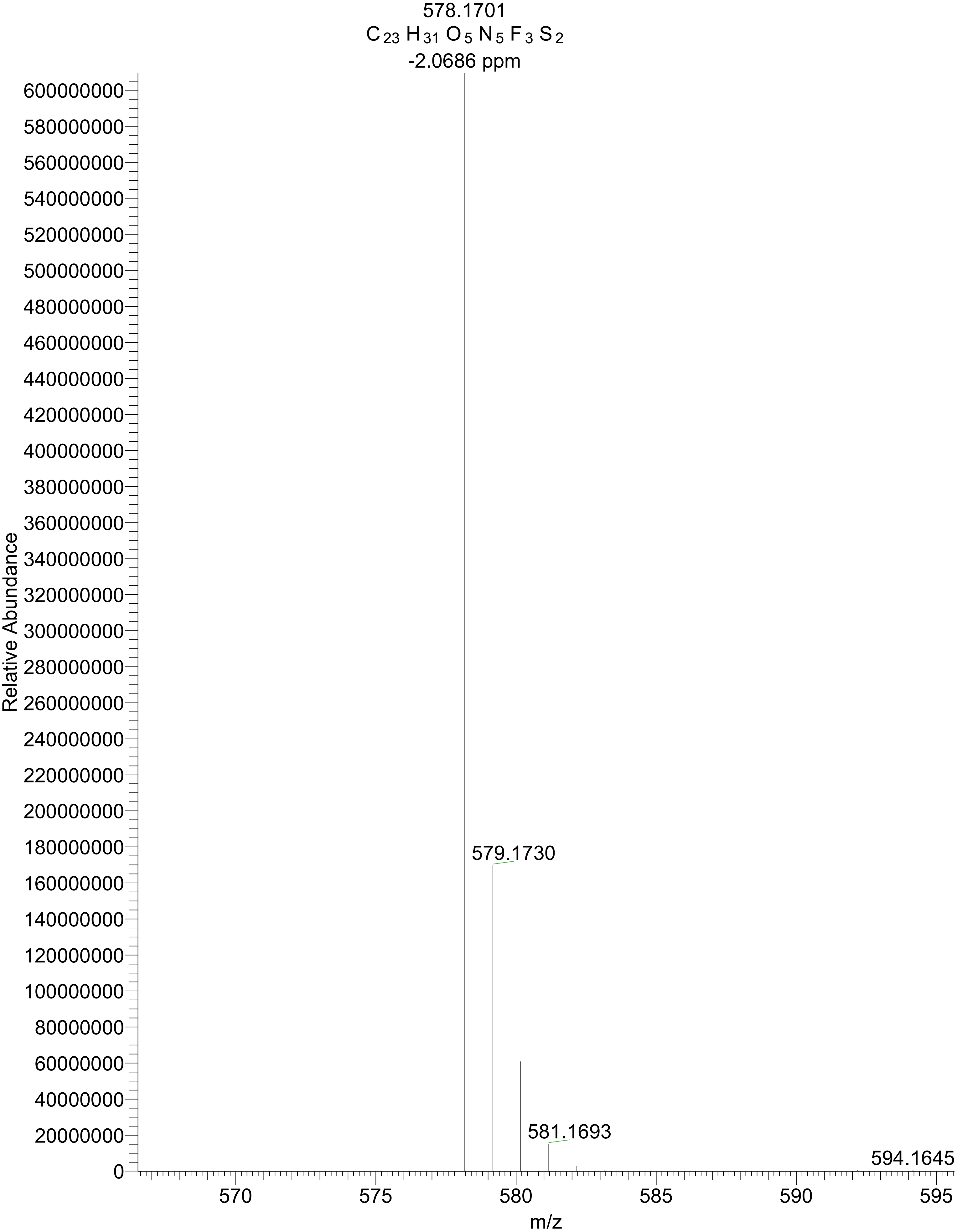

18102023_175A Sm (Mn, 3x3)

3: Diode Array
Range: 1.159e+2

| Time | Height | Area | Area% |
| --- | --- | --- | --- |
| 1.24 | 1888221 | 27072.94 | 1.02 |
| 1.27 | 115441544 | 2571551.50 | 97.17 |
| 1.35 | 1343895 | 24852.90 | 0.94 |
| 1.62 | 1267519 | 22927.59 | 0.87 |

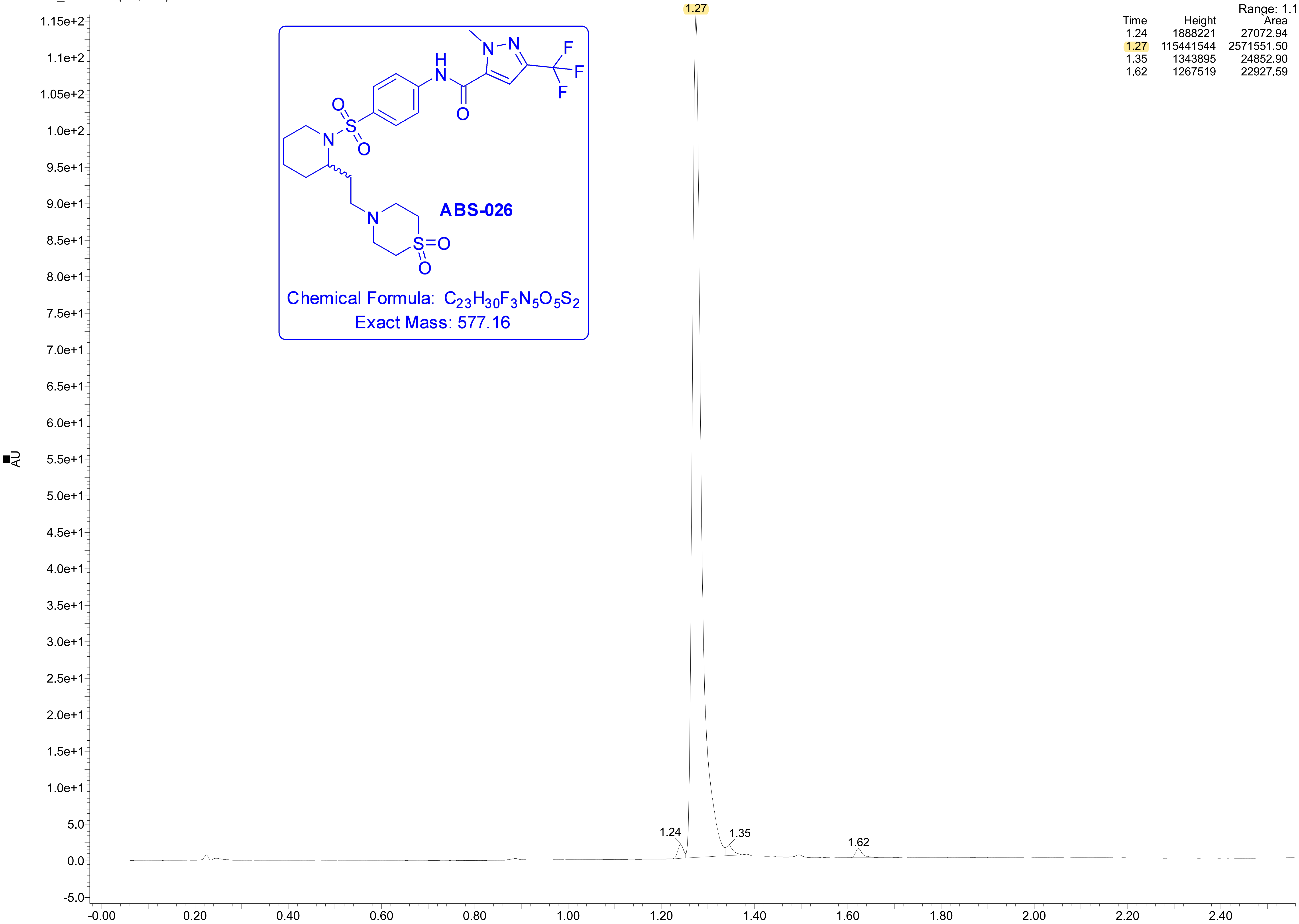

18102023_175A

1: Scan ES+
TIC
2.70e8

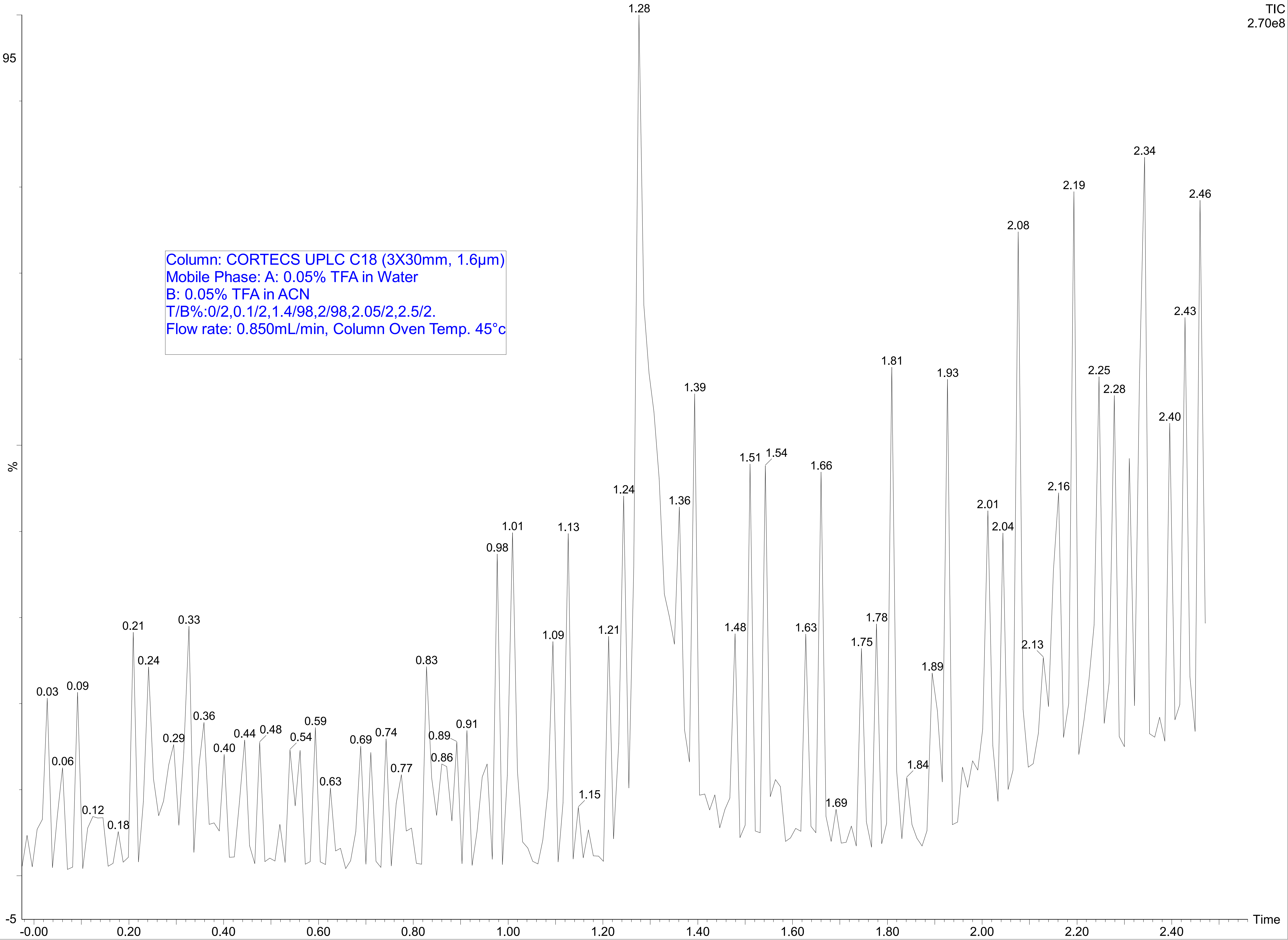

18102023_175A 120 (1.274)

1: Scan ES+
2.57e6

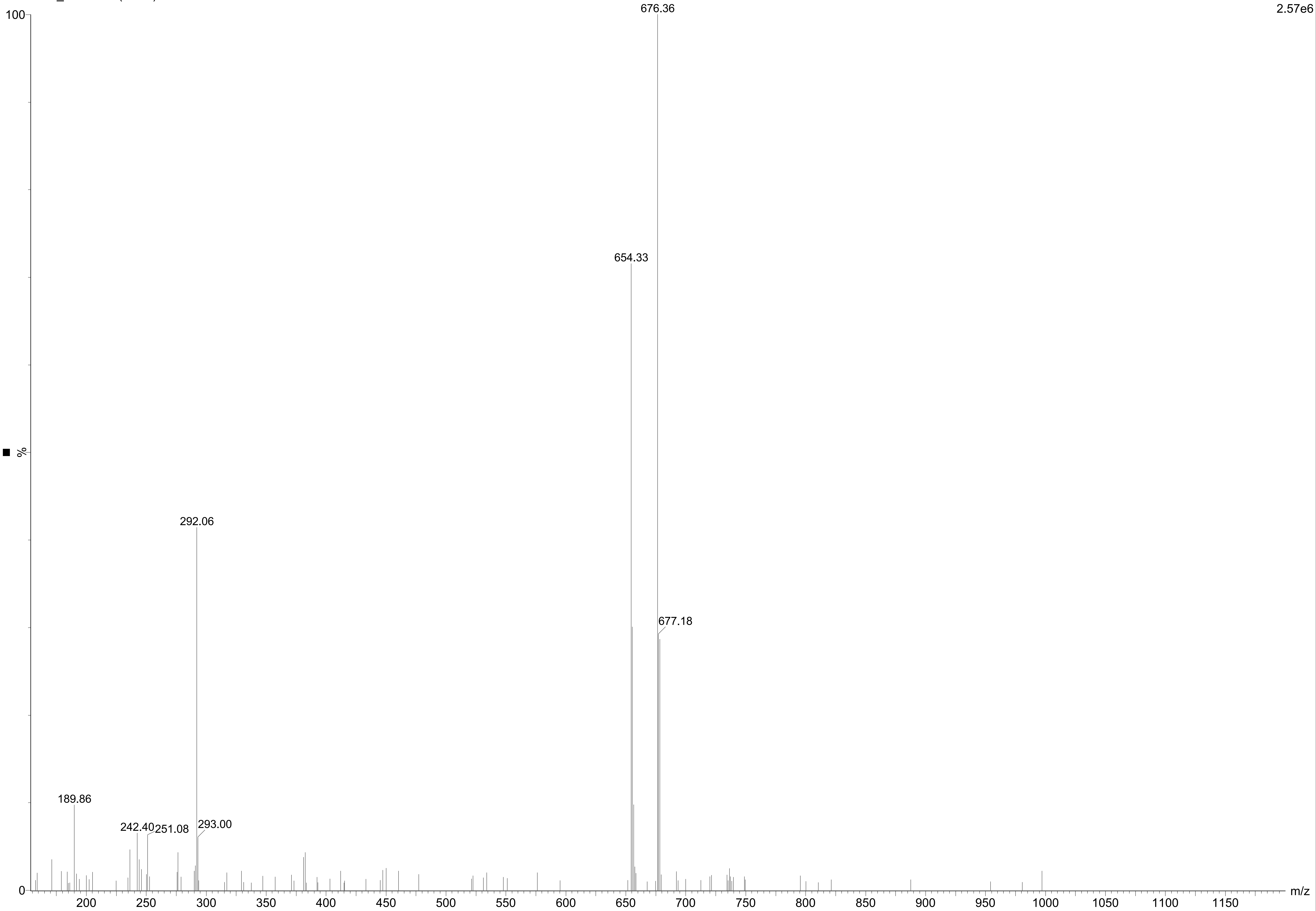

18102023_175A 123 (1.306)

1: Scan ES+
8.31e7

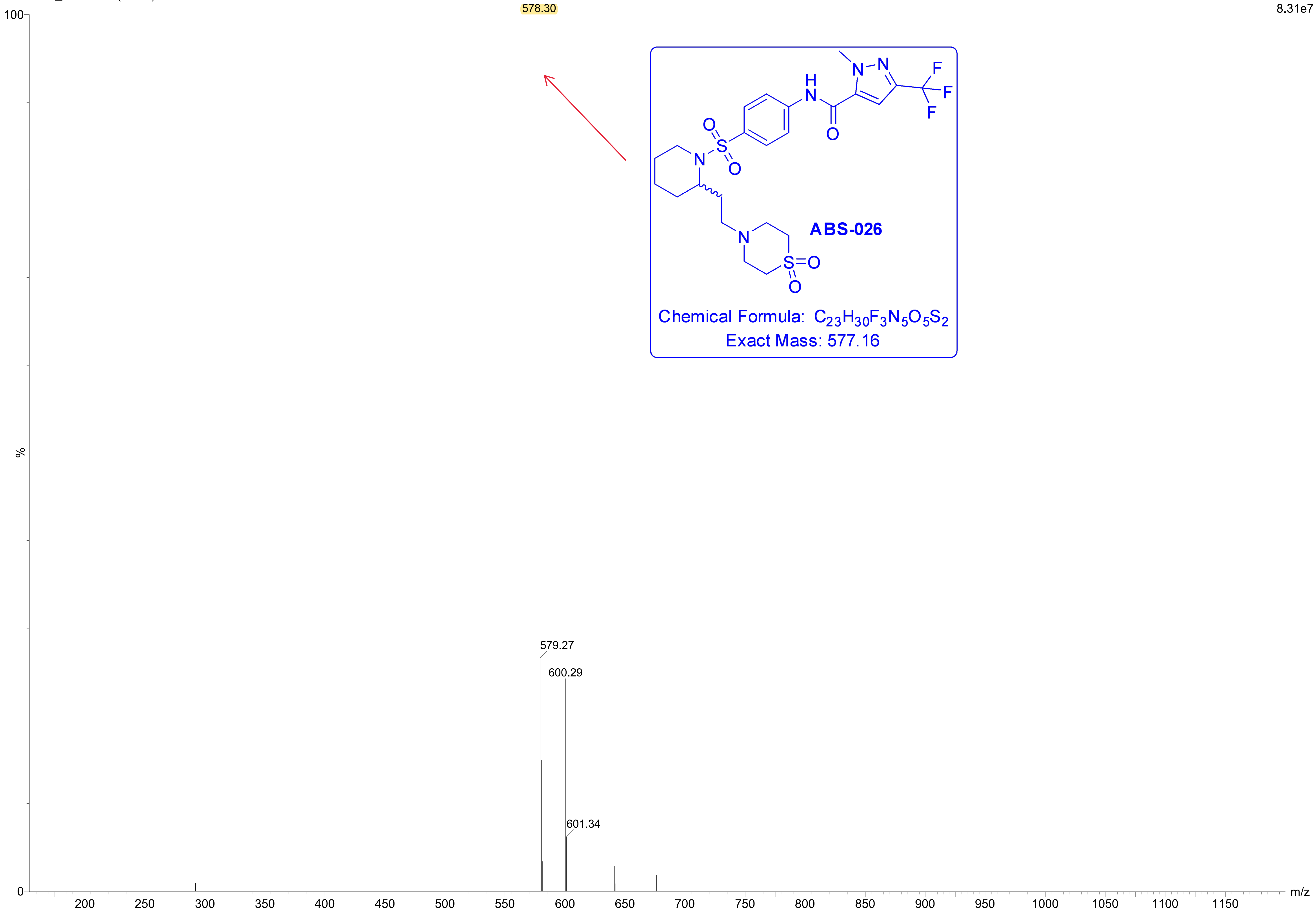

### SAI LIFE SCIENCE LTD

#### HPLC REPORT

Sample Name :- 105604-001-064-ISOMER2
Sample Type : ATR
TRFNo : ATMEDU22023-446223
Vial: 2:A,6
Injection #: 1
Injection Volume: 0.50 ul
Run Time: 11.0 Minutes
Date Acquired: 18-10-2023 22:07:27 IST
Date Processed: 18-10-2023 22:25:19 IST

Acquired By: MCAnalyst
Sample Set Name: 18102023_FA
Acq. Method Set: Fa Bakerbond 11 min
Processing Method: 18102023
Channel Name: PDA Max Plot 190.0 - 800.0
Proc. Chnl. Descr.: PDA Spectrum PDA MaxPlot

Column: Bakerbond 1.8um C18 100 mm X 2.1 mm
Mobile Phase A: 0.05% FA in Water
Mobile Phase B: 0.05% FA in Acetonitrile
Colum Temperature: 40°C
Flow Rate: 0.5 mL/ min
Gradient: 0/5, 1/5, 6/95, 8.5/95, 8.8/5, 11/5
Diluent: ACN : Water
Instrument ID: AMC-UPLC-07

**Auto-Scaled Chromatogram**

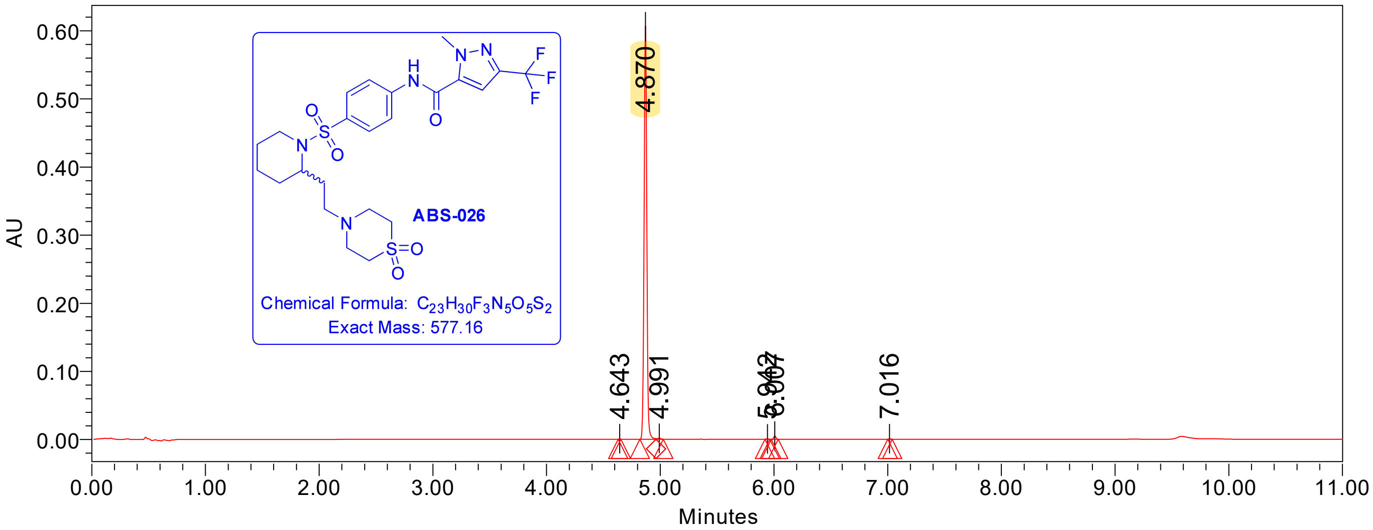

PDA Result Table

| | RT | Area (µV*sec) | % Area |
|---|---|---|---|
| 1 | 4.643 | 654 | 0.07 |
| 2 | 4.870 | 990821 | 98.69 |
| 3 | 4.991 | 3760 | 0.37 |
| 4 | 5.942 | 807 | 0.08 |
| 5 | 6.007 | 6936 | 0.69 |
| 6 | 7.016 | 997 | 0.10 |

**D:\ALC-04\2023\OCT-2023\19102023 G01.lcd**

Sai
make it better together

**Acquired by : VJ**
**Sample Name : 105604-001-064-ISOMER1 &2**
**Sample ID : ATMEDU22023-446210 +446224**
**Vail # : 23**
**Injection Volume : 10 uL**
**Data File Name : 19102023 G01.lcd**
**Method File Name : CHIRAL-MET-A.lcm**
**Report File Name : Default.lcr**
**Data Acquired : 10/19/2023 9:55:45 AM**
**Description : Column:: CHIRALPAK- IG ( (250 x 4.6mm,5µm)**
**Mobile Phase A: MeOH**
**A:100 %**
**Flow : 1.0 ml/min**
**COLUMN ID: PDA : IG-011**
**PUR REF :436680**

**105604-001-064-ISOMER1 &2 D:\ALC-04\2023\OCT-2023\19102023 G01.lcd**

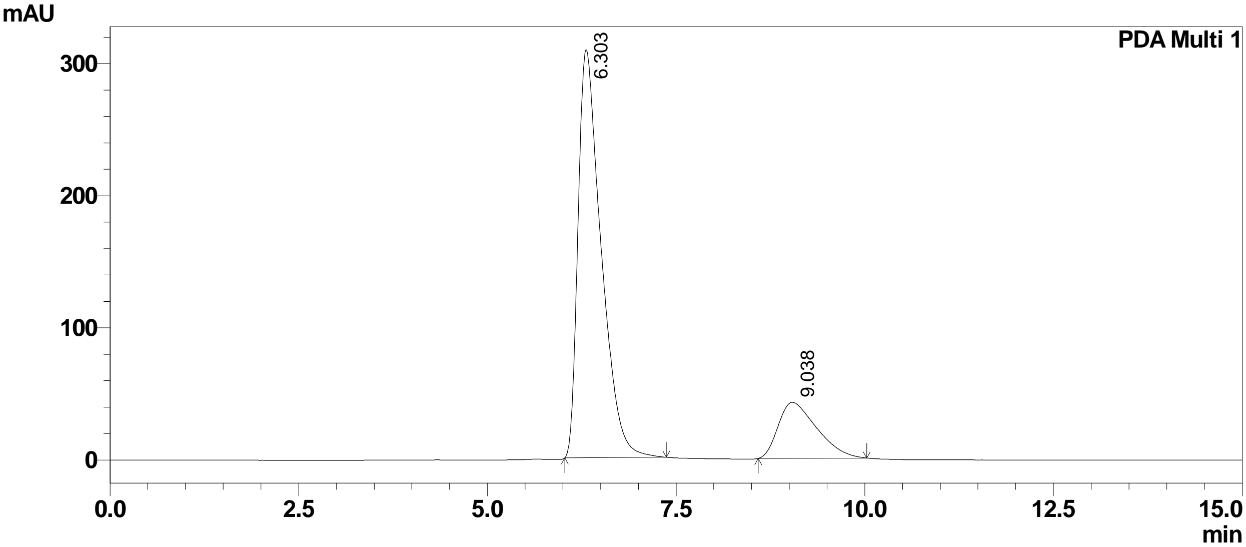

1 PDA Multi 1/280nm 4nm

**PeakTable**

**PDA Ch1 280nm 4nm**

| Peak# | Ret. Time | Area | Height | Area % |
| --- | --- | --- | --- | --- |
| 1 | 6.303 | 6558890 | 308728 | 81.395 |
| 2 | 9.038 | 1499248 | 42326 | 18.605 |
| Total | | 8058138 | 351055 | 100.000 |

**D:\ALC-04\2023\OCT-2023\19102023 G02.lcd**

Sai
make it better together

**Acquired by : VJ**
**Sample Name : 105604-001-064-ISOMER2**
**Sample ID : ATMEDU22023-446224**
**Vail # : 24**
**Injection Volume : 10 uL**
**Data File Name : 19102023 G02.lcd**
**Method File Name : CHIRAL-MET-A.lcm**
**Report File Name : Default.lcr**
**Data Acquired : 10/19/2023 10:13:04 AM**
**Description : Column:: CHIRALPAK- IG ( (250 x 4.6mm,5µm)**
**Mobile Phase A: MeOH**
**A:100 %**
**Flow : 1.0 ml/min**
**COLUMN ID: PDA : IG-011**
**PUR REF :436680**

**105604-001-064-ISOMER2 D:\ALC-04\2023\OCT-2023\19102023 G02.lcd**

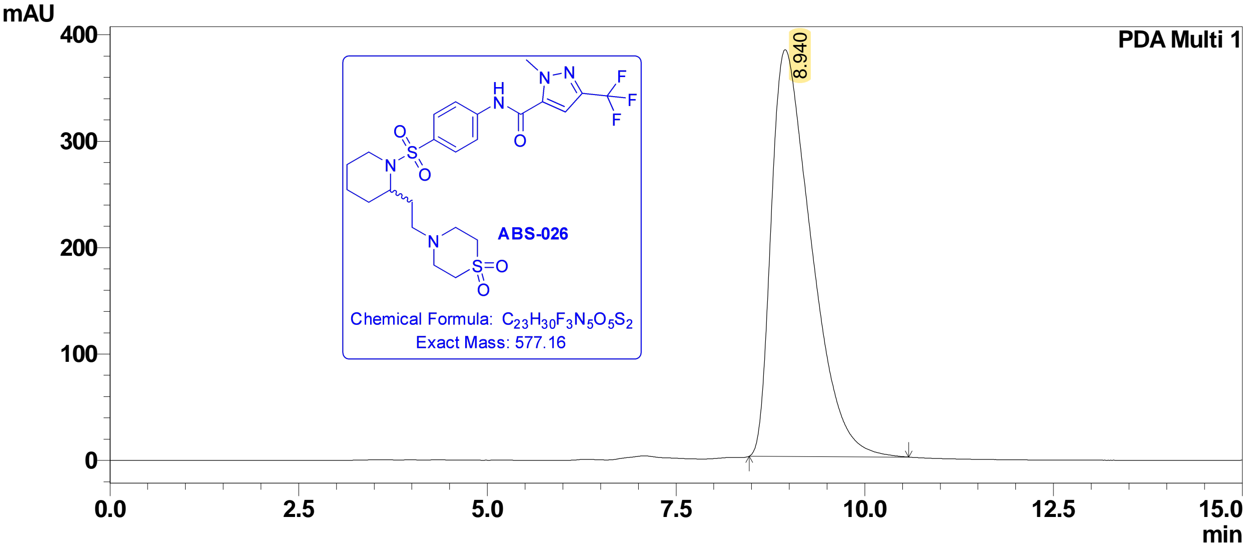

1 PDA Multi 1/280nm 4nm

**PeakTable**

**PDA Ch1 280nm 4nm**

| Peak# | Ret. Time | Area | Height | Area % |
| --- | --- | --- | --- | --- |
| 1 | 8.940 | 14099135 | 382144 | 100.000 |
| Total | | 14099135 | 382144 | 100.000 |

**D:\ALC-04\2023\OCT-2023\19102023 G01.lcd**

Sai
make it better together

**Acquired by : VJ**
**Sample Name : 105604-001-064-ISOMER1 &2**
**Sample ID : ATMEDU22023-446210 +446224**
**Vail # : 23**
**Injection Volume : 10 uL**
**Data File Name : 19102023 G01.lcd**
**Method File Name : CHIRAL-MET-A.lcm**
**Report File Name : Default.lcr**
**Data Acquired : 10/19/2023 9:55:45 AM**
**Description : Column:: CHIRALPAK- IG ( (250 x 4.6mm,5µm)**
**Mobile Phase A: MeOH**
**A:100 %**
**Flow : 1.0 ml/min**
**COLUMN ID: PDA : IG-011**
**PUR REF :436680**

**105604-001-064-ISOMER1 &2 D:\ALC-04\2023\OCT-2023\19102023 G01.lcd**

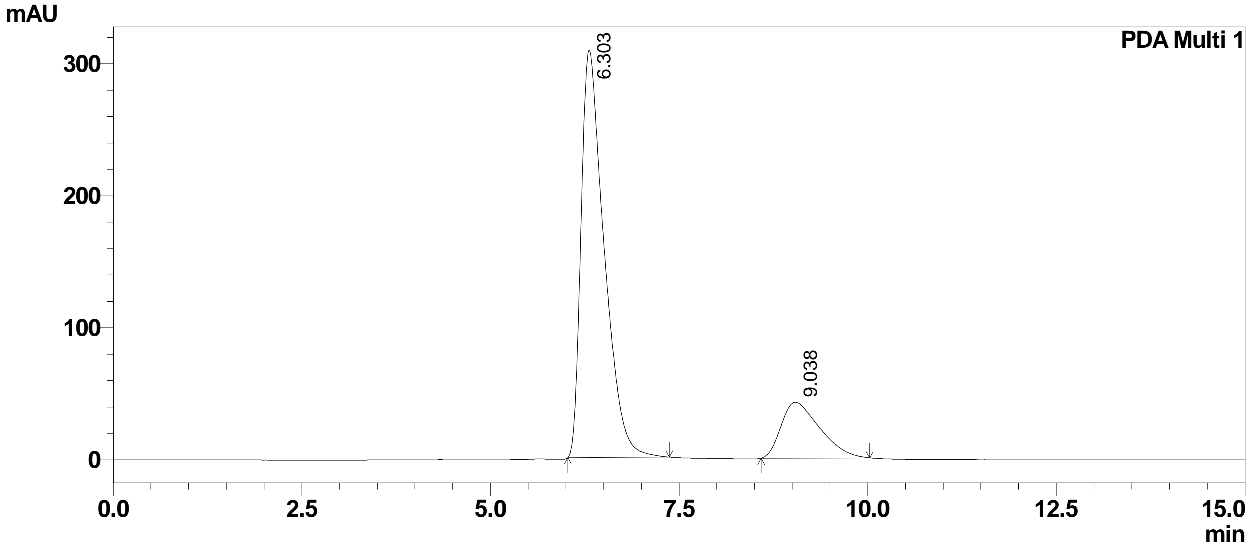

1 PDA Multi 1/280nm 4nm

**PeakTable**

**PDA Ch1 280nm 4nm**

| Peak# | Ret. Time | Area | Height | Area % |
| --- | --- | --- | --- | --- |
| 1 | 6.303 | 6558890 | 308728 | 81.395 |
| 2 | 9.038 | 1499248 | 42326 | 18.605 |
| Total | | 8058138 | 351055 | 100.000 |

**D:\ALC-04\2023\OCT-2023\19102023 G03.lcd**

Sai
make it better together

**Acquired by : VJ**
**Sample Name : 105604-001-064-ISOMER1**
**Sample ID : ATMEDU22023-446210**
**Vail # : 25**
**Injection Volume : 10 uL**
**Data File Name : 19102023 G03.lcd**
**Method File Name : CHIRAL-MET-A.lcm**
**Report File Name : Default.lcr**
**Data Acquired : 10/19/2023 10:31:52 AM**
**Description : Column:: CHIRALPAK- IG ( (250 x 4.6mm,5µm)**
**Mobile Phase A: MeOH**
**A:100 %**
**Flow : 1.0 ml/min**
**COLUMN ID: PDA : IG-011**
**PUR REF :436680**

**105604-001-064-ISOMER1 D:\ALC-04\2023\OCT-2023\19102023 G03.lcd**

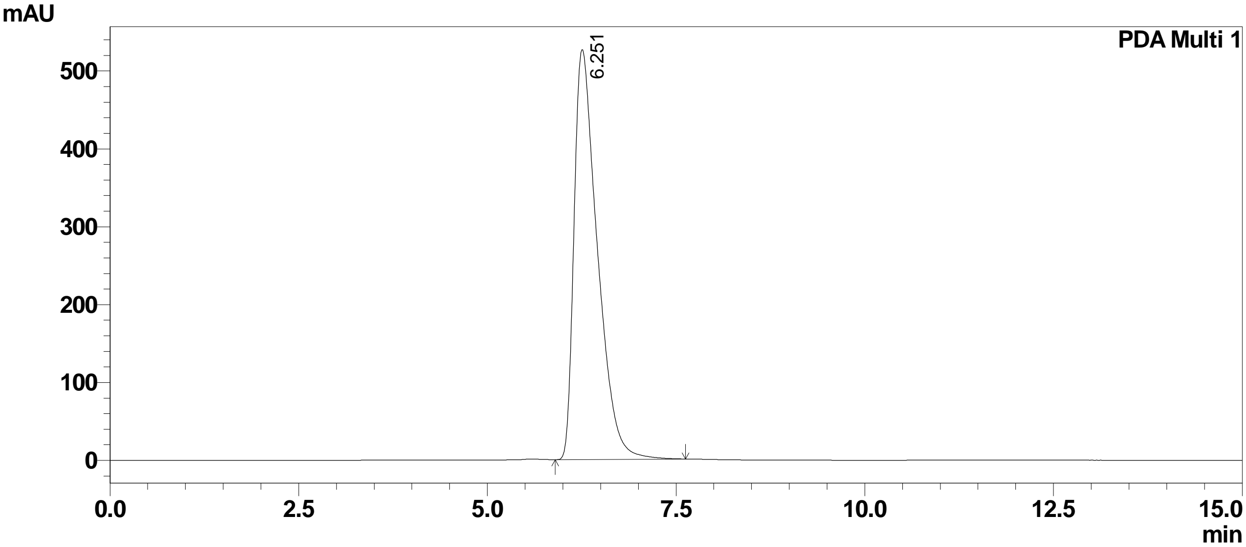

1 PDA Multi 1/280nm 4nm

**PeakTable**

**PDA Ch1 280nm 4nm**

| Peak# | Ret. Time | Area | Height | Area % |
| --- | --- | --- | --- | --- |
| 1 | 6.251 | 11311283 | 526383 | 100.000 |
| Total | | 11311283 | 526383 | 100.000 |

105604-001-064-ISOMER1{ATMEDU22025-654292} IN DMSO-d6
1H
FILE NO: 171025BM100-654292
BRUKER 400MHZ
AMC-NMR-09

Sai
Make it better together

Current Data Parameters

| | |
|---|---|
| NAME | 171025BM100-654292 |
| EXPNO | 10 |
| PROCNO | 1 |

F2 - Acquisition Parameters

| | |
|---|---|
| Date_ | 20251019 |
| Time | 21.32 |
| INSTRUM | Avance |
| PROBHD | Z163739_1187 |
| PULPROG | zg30 |
| TD | 65536 |
| SOLVENT | DMSO |
| NS | 32 |
| DS | 2 |
| SWH | 8196.721 |
| FIDRES | 0.250144 |
| AQ | 3.9976960 |
| RG | 101 |
| DW | 0.000 |
| DE | 13.89 |
| TE | 298.2 |
| D1 | 1.00000000 |
| TD0 | 1 |
| SFO1 | 400.3324720 |
| NUC1 | 1H |
| P0 | 2.67 |
| P1 | 8.00 |
| PLW1 | 24.17200000 |

F2 - Processing parameters

| | |
|---|---|
| SI | 65536 |
| SF | 400.3300023 MHz |
| WDW | EM |
| SSB | 0 |
| LB | 0.30 Hz |
| GB | 0 |
| PC | 1.00 |

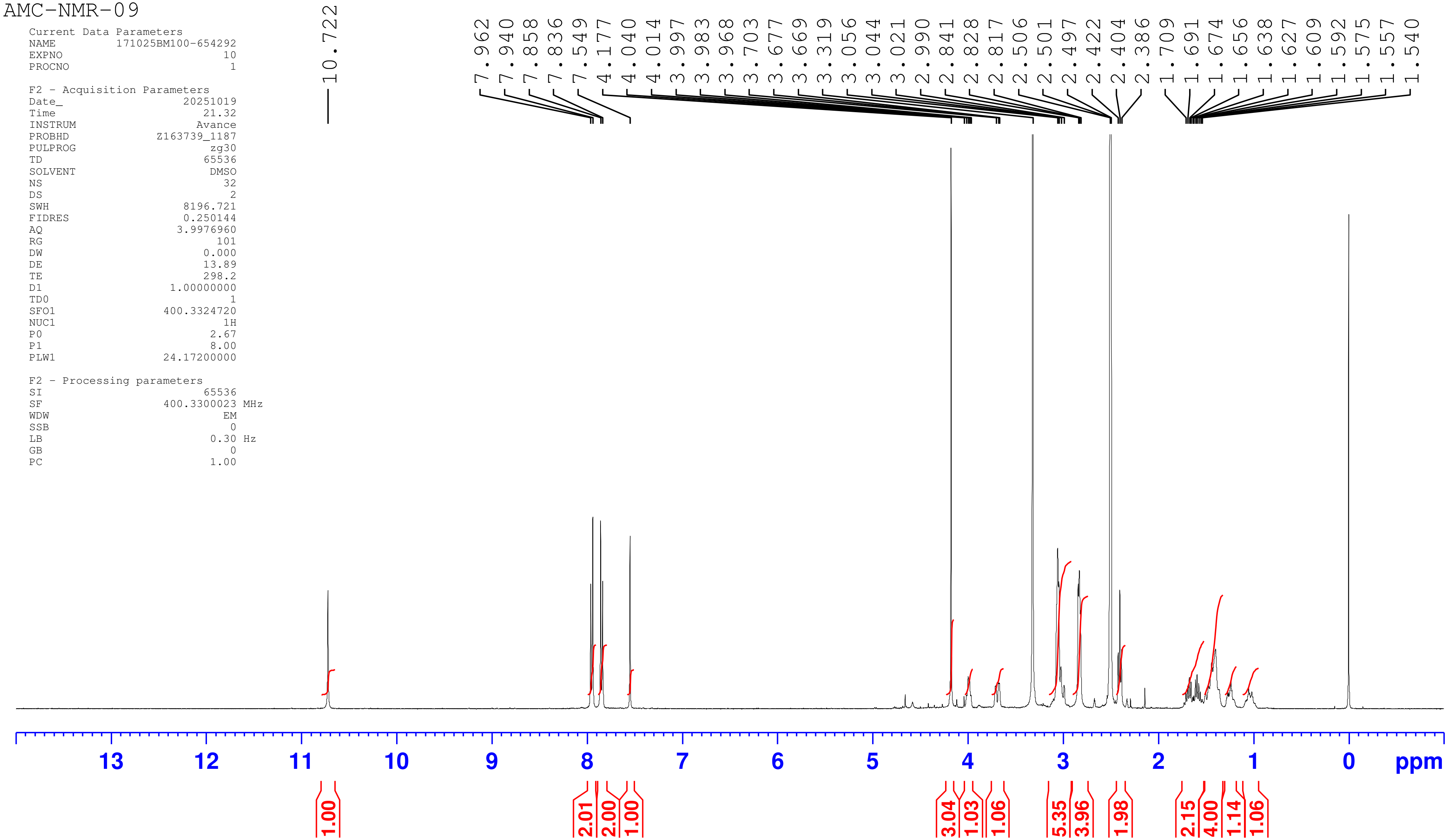

105604-001-064-ISOMER1{ATMEDU22025-654292}    IN DMSO-d6
C13 EXPT
FILE N0 : 231025BM091-654292
BRUKER 400 MHz
AMC-NMR-007

Sai Make it better together

Current Data Parameters

| | |
|---|---|
| NAME | 231025BM091-654292 |
| EXPNO | 150 |
| PROCNO | 1 |

F2 - Acquisition Parameters

| | |
|---|---|
| Date_ | 20251024 |
| Time | 5.56 |
| INSTRUM | Avance |
| PROBHD | Z167430_0066 |
| PULPROG | zgpg30 |
| TD | 65536 |
| SOLVENT | DMSO |
| NS | 7800 |
| DS | 4 |
| SWH | 23809.524 |
| FIDRES | 0.726609 |
| AQ | 1.3762560 |
| RG | 3.2 |
| DW | 0.000 |
| DE | 18.00 |
| TE | 298.2 |
| D1 | 2.00000000 |
| D11 | 0.03000000 |
| TD0 | 1 |
| SFO1 | 100.6907281 |
| NUC1 | 13C |
| P0 | 3.33 |
| P1 | 10.00 |
| PLW1 | 48.06700000 |
| SFO2 | 400.4016016 |
| NUC2 | 1H |
| CPDPRG2 | waltz65 |
| PCPD2 | 80.00 |
| PLW2 | 8.89120000 |
| PLW12 | 0.19814955 |
| PLW13 | 0.09931255 |

F2 - Processing parameters

| | | |
|---|---|---|
| SI | 32768 | |
| SF | 100.6807097 | MHz |
| WDW | EM | |
| SSB | 0 | |
| LB | 1.00 | Hz |
| GB | 0 | |
| PC | 1.40 | |

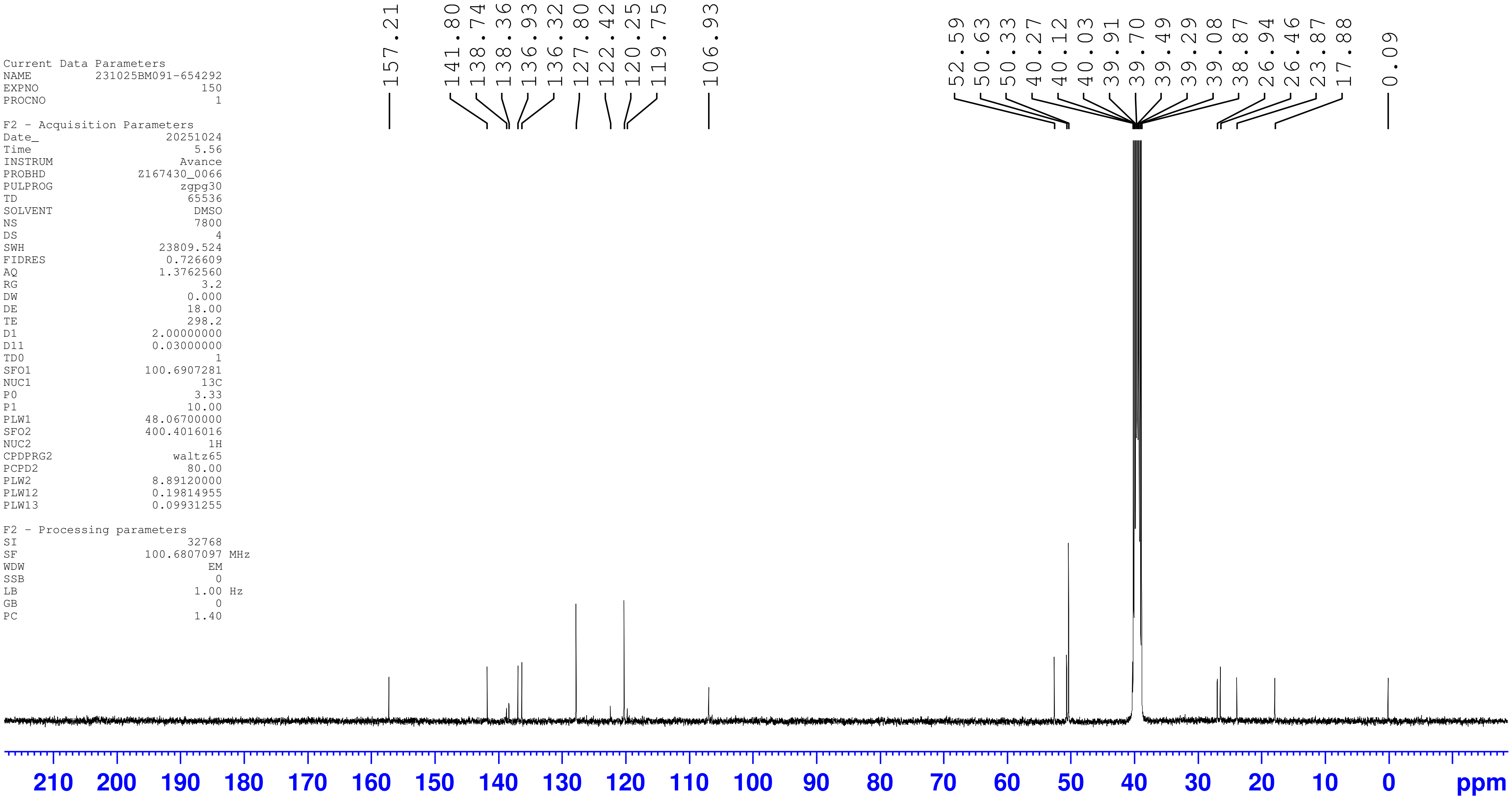

105604-001-064-ISOMER1 #749-789 RT: 1.30-1.36 AV: 11 NL: 2.27E8
T: FTMS + c ESI Full ms [100.0000-800.0000]

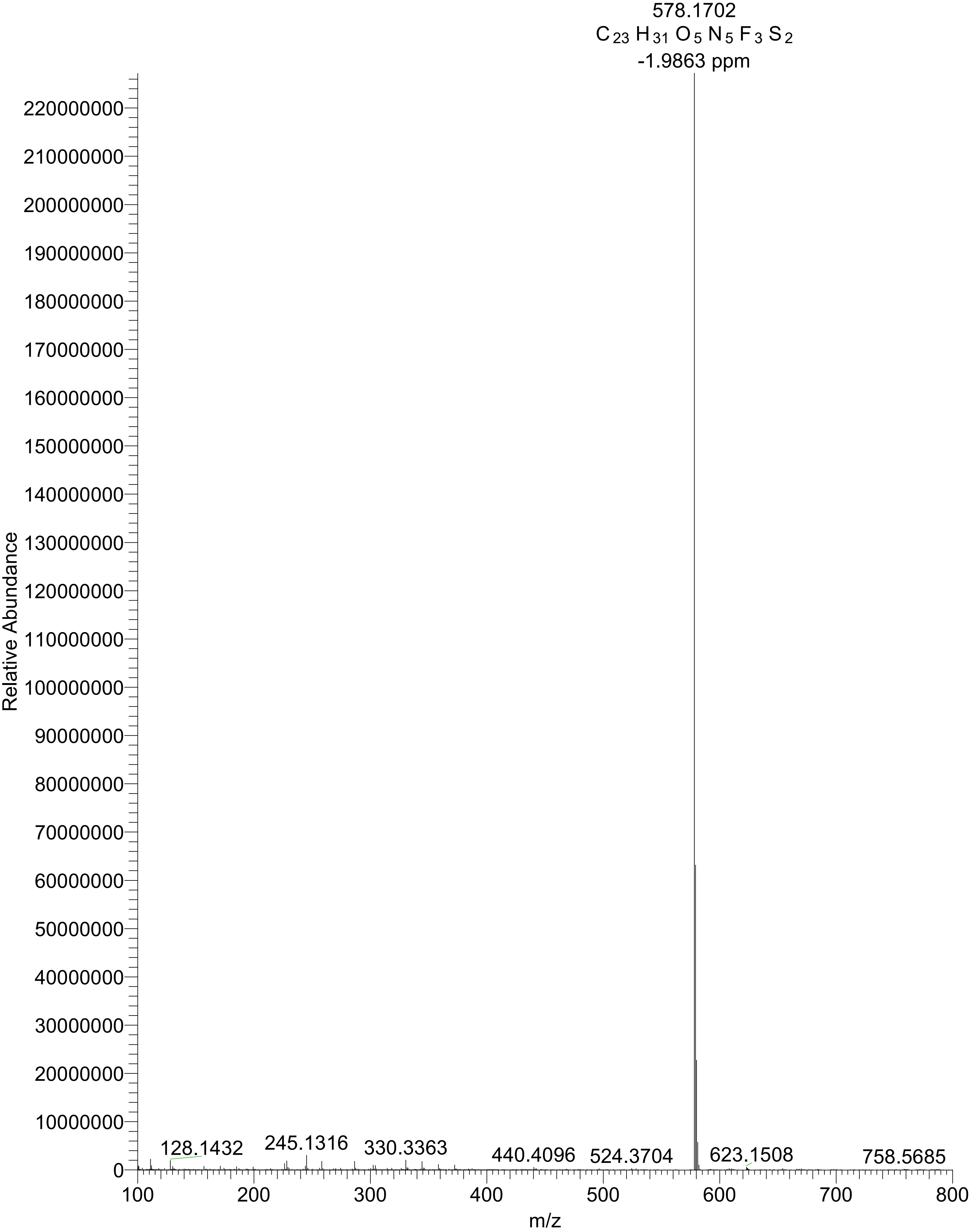

105604-001-064-ISOMER1 #749-789 RT: 1.30-1.36 AV: 11 NL: 2.27E8
T: FTMS + c ESI Full ms [100.0000-800.0000]

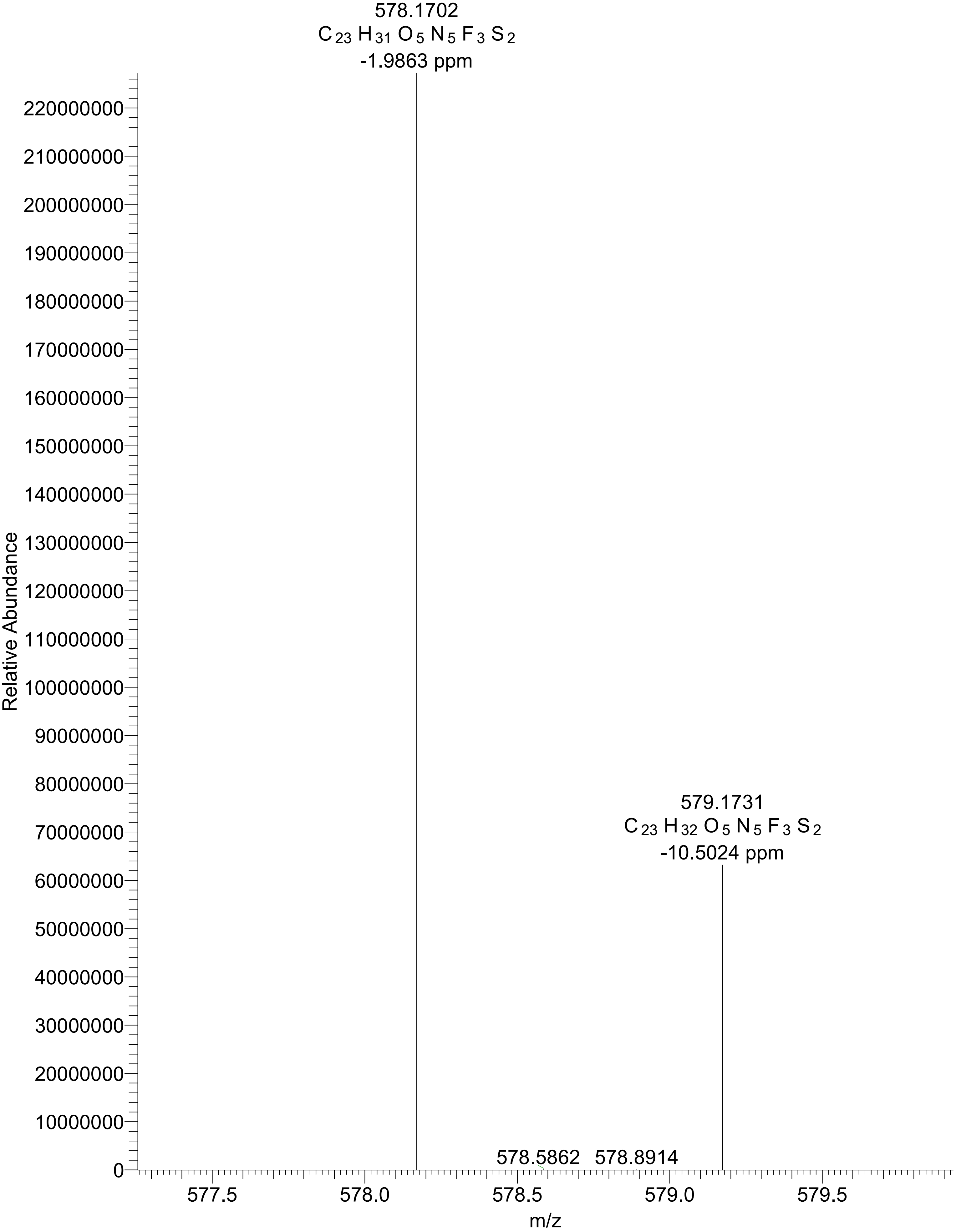

18102023_174B Sm (Mn, 3x3)

3: Diode Array
Range: 9.578e+1

| Time | Height | Area | Area% |
| --- | --- | --- | --- |
| 1.24 | 497956 | 7966.11 | 0.38 |
| 1.27 | 95461568 | 2082866.63 | 99.29 |
| 1.49 | 312057 | 6955.35 | 0.33 |

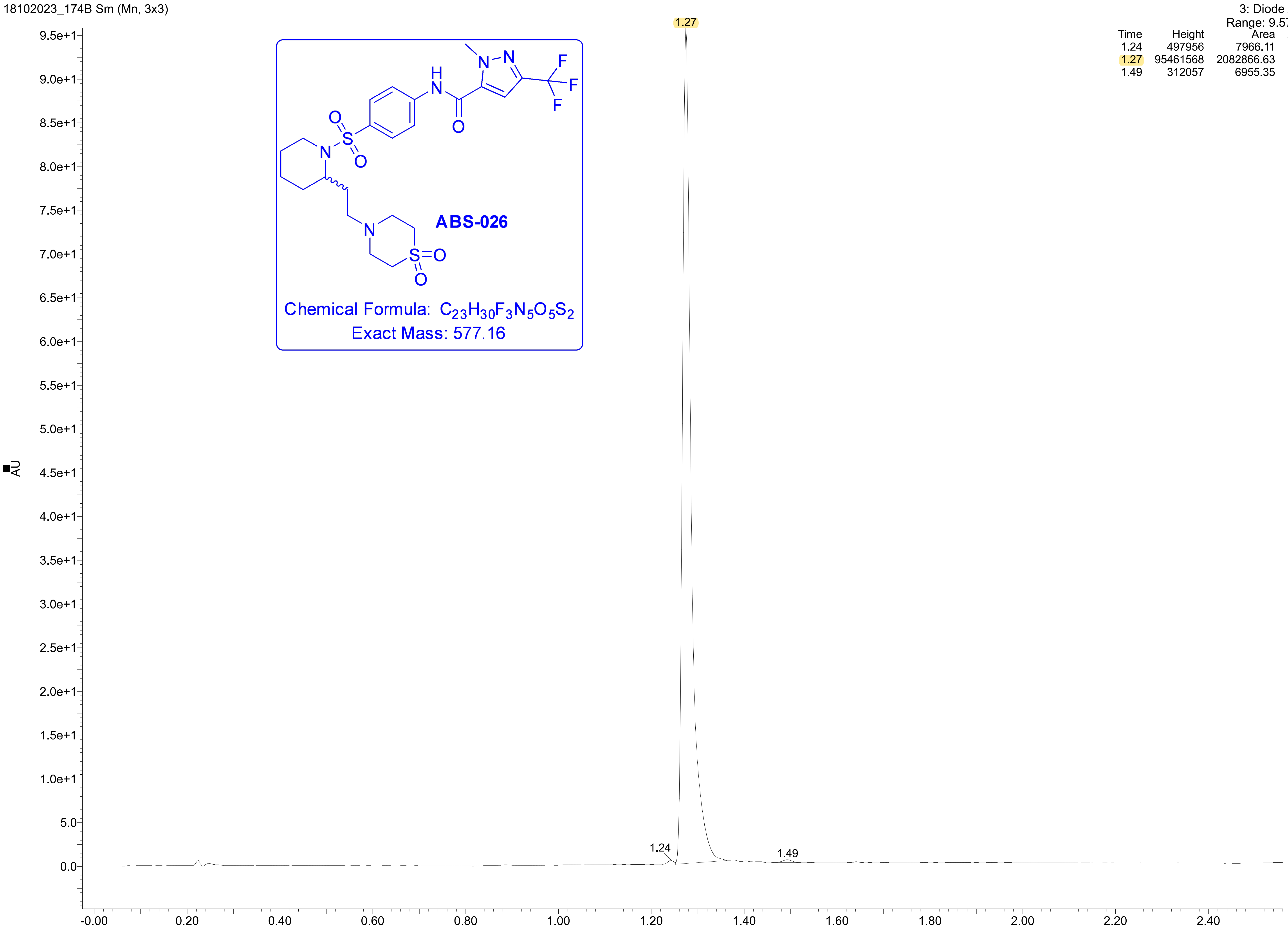

18102023_174B

1: Scan ES+
TIC
2.80e8

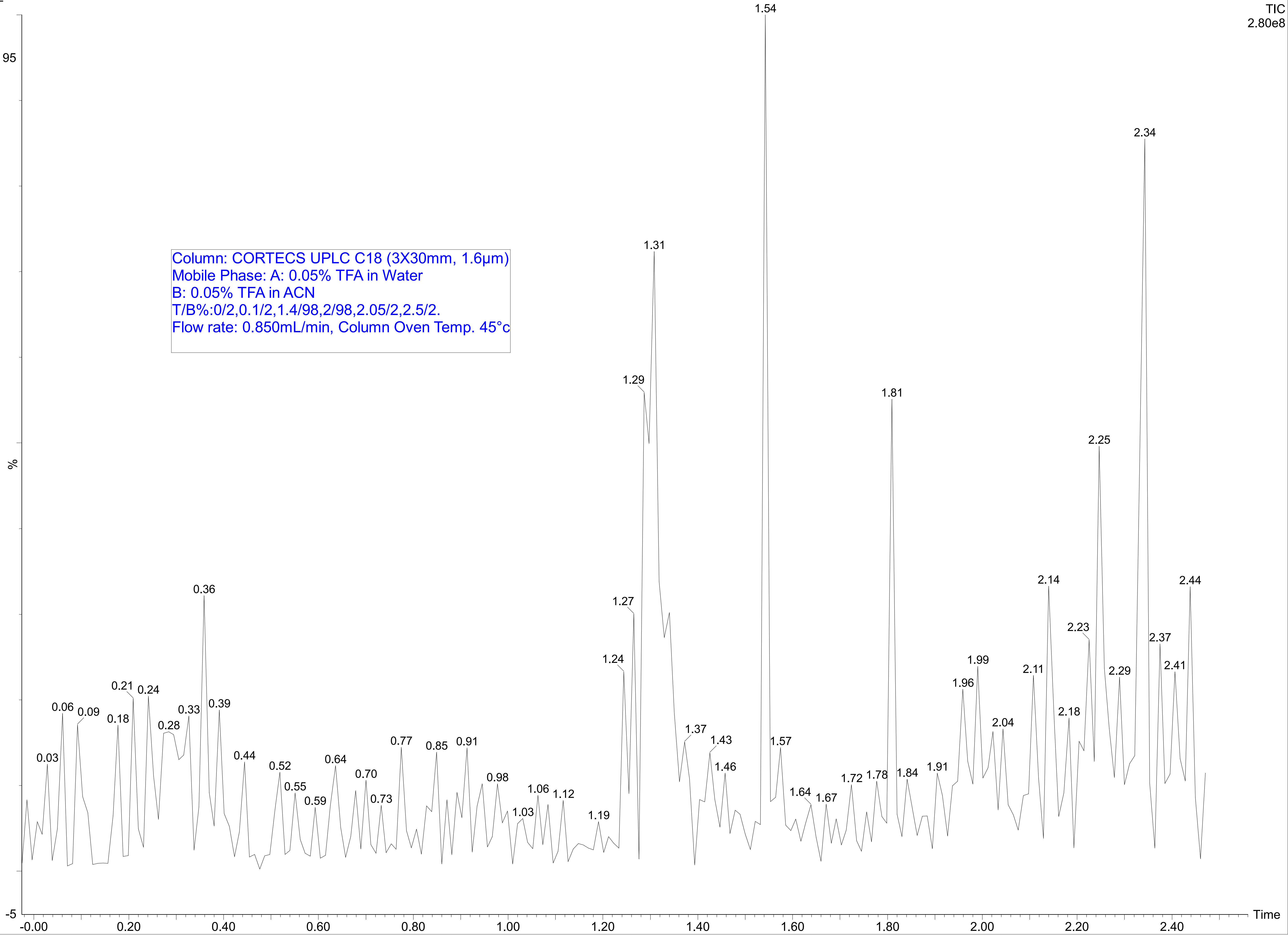

18102023_174B 124 (1.317)

1: Scan ES+
8.11e7

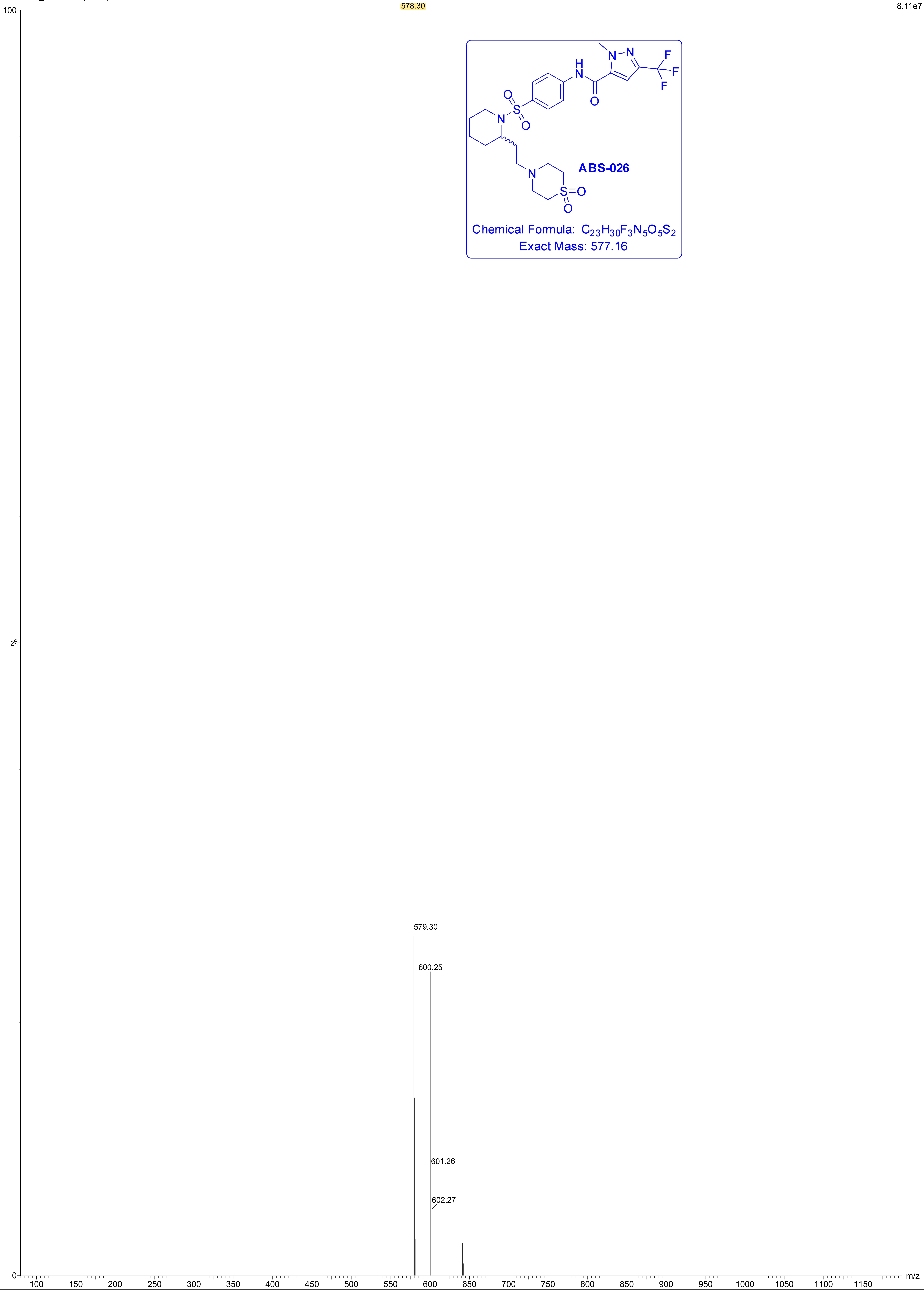

### SAI LIFE SCIENCE LTD

#### HPLC REPORT

Sample Name :- 105604-001-064-ISOMER1
Sample Type : ATR
TRFNo : ATMEDU22023-446209

| | | | |
|---|---|---|---|
| Vial: | 2:A,7 | Acquired By: | MCAnalyst |
| Injection #: | 1 | Sample Set Name: | 18102023_FA |
| Injection Volume: | 0.50 ul | Acq. Method Set: | Fa Bakerbond 11 min |
| Run Time: | 11.0 Minutes | Processing Method: | 18102023 |
| Date Acquired: | 18-10-2023 22:19:18 IST | Channel Name: | PDA Max Plot 190.0 - 800.0 |
| Date Processed: | 18-10-2023 22:31:09 IST | Proc. Chnl. Descr.: | PDA Spectrum PDA MaxPlot |

Column: Bakerbond 1.8um C18 100 mm X 2.1 mm
Mobile Phase A: 0.05% FA in Water
Mobile Phase B: 0.05% FA in Acetonitrile
Colum Temperature: 40°C
Flow Rate: 0.5 mL/ min
Gradient: 0/5, 1/5, 6/95, 8.5/95, 8.8/5, 11/5
Diluent: ACN : Water
Instrument ID: AMC-UPLC-07

**Auto-Scaled Chromatogram**

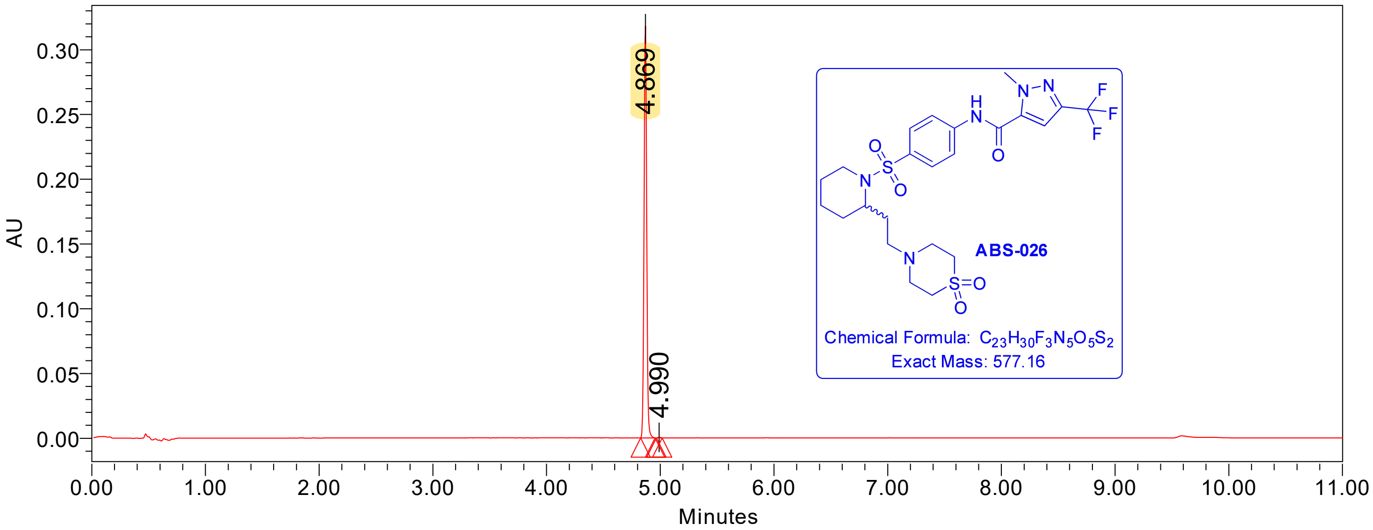

PDA Result Table

| | RT | Area (µV*sec) | % Area |
|---|---|---|---|
| 1 | 4.869 | 510176 | 99.85 |
| 2 | 4.990 | 751 | 0.15 |

**D:\ALC-04\2023\OCT-2023\19102023 G01.lcd**

Sai
make it better together

**Acquired by : VJ**
**Sample Name : 105604-001-064-ISOMER1 &2**
**Sample ID : ATMEDU22023-446210 +446224**
**Vail # : 23**
**Injection Volume : 10 uL**
**Data File Name : 19102023 G01.lcd**
**Method File Name : CHIRAL-MET-A.lcm**
**Report File Name : Default.lcr**
**Data Acquired : 10/19/2023 9:55:45 AM**
**Description : Column:: CHIRALPAK- IG ( (250 x 4.6mm,5µm)**
**Mobile Phase A: MeOH**
**A:100 %**
**Flow : 1.0 ml/min**
**COLUMN ID: PDA : IG-011**
**PUR REF :436680**

**105604-001-064-ISOMER1 &2 D:\ALC-04\2023\OCT-2023\19102023 G01.lcd**

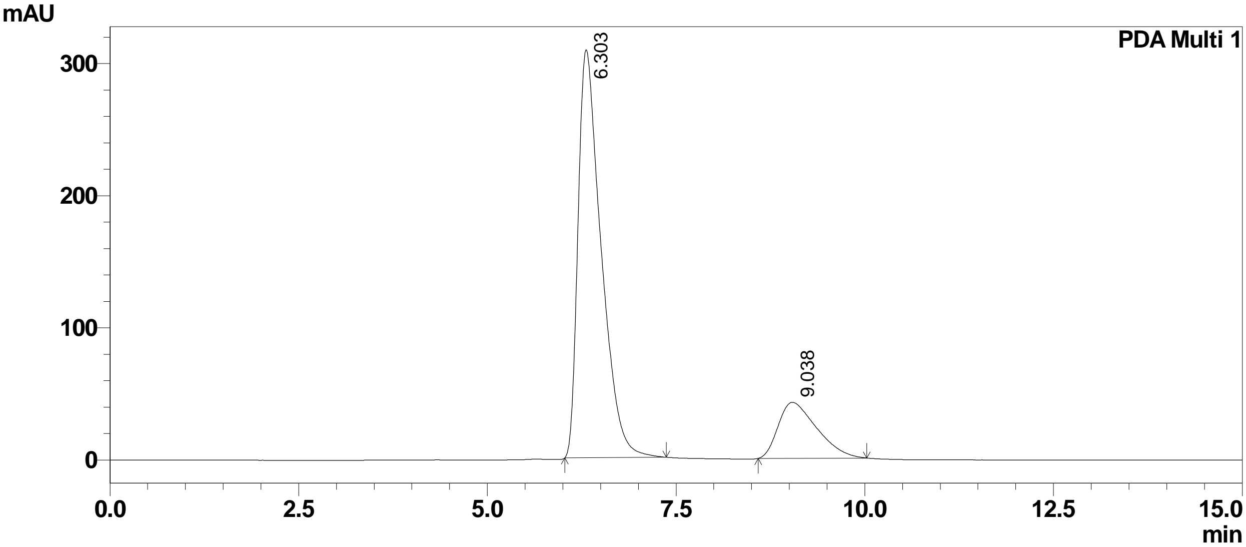

1 PDA Multi 1/280nm 4nm

**PeakTable**

**PDA Ch1 280nm 4nm**

| Peak# | Ret. Time | Area | Height | Area % |
| --- | --- | --- | --- | --- |
| 1 | 6.303 | 6558890 | 308728 | 81.395 |
| 2 | 9.038 | 1499248 | 42326 | 18.605 |
| Total | | 8058138 | 351055 | 100.000 |

**D:\ALC-04\2023\OCT-2023\19102023 G03.lcd**

**Acquired by : VJ**<br>
**Sample Name : 105604-001-064-ISOMER1**<br>
**Sample ID : ATMEDU22023-446210**<br>
**Vail # : 25**<br>
**Injection Volume : 10 uL**<br>
**Data File Name : 19102023 G03.lcd**<br>
**Method File Name : CHIRAL-MET-A.lcm**<br>
**Report File Name : Default.lcr**<br>
**Data Acquired : 10/19/2023 10:31:52 AM**<br>
**Description : Column:: CHIRALPAK- IG ( (250 x 4.6mm,5µm)**<br>
**Mobile Phase A: MeOH**<br>
**A:100 %**<br>
**Flow : 1.0 ml/min**<br>
**COLUMN ID: PDA : IG-011**<br>
**PUR REF :436680**

Sai<br>
make it better together

**105604-001-064-ISOMER1 D:\ALC-04\2023\OCT-2023\19102023 G03.lcd**

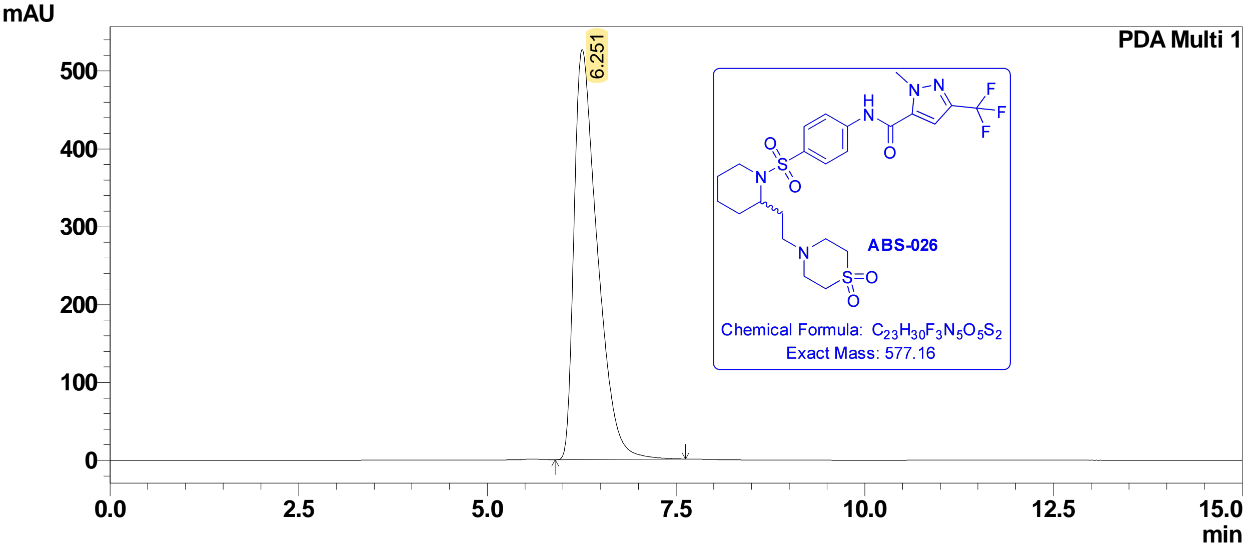

1 PDA Multi 1/280nm 4nm

**PeakTable**

**PDA Ch1 280nm 4nm**

| Peak# | Ret. Time | Area | Height | Area % |
| --- | --- | --- | --- | --- |
| 1 | 6.251 | 11311283 | 526383 | 100.000 |
| Total | | 11311283 | 526383 | 100.000 |

### D:\ALC-04\2023\OCT-2023\19102023 G01.lcd

Sai
make it better together

**Acquired by : VJ**
**Sample Name : 105604-001-064-ISOMER1 &2**
**Sample ID : ATMEDU22023-446210 +446224**
**Vail # : 23**
**Injection Volume : 10 uL**
**Data File Name : 19102023 G01.lcd**
**Method File Name : CHIRAL-MET-A.lcm**
**Report File Name : Default.lcr**
**Data Acquired : 10/19/2023 9:55:45 AM**
**Description : Column:: CHIRALPAK- IG ( (250 x 4.6mm,5µm)**
**Mobile Phase A: MeOH**
**A:100 %**
**Flow : 1.0 ml/min**
**COLUMN ID: PDA : IG-011**
**PUR REF :436680**

**105604-001-064-ISOMER1 &2 D:\ALC-04\2023\OCT-2023\19102023 G01.lcd**

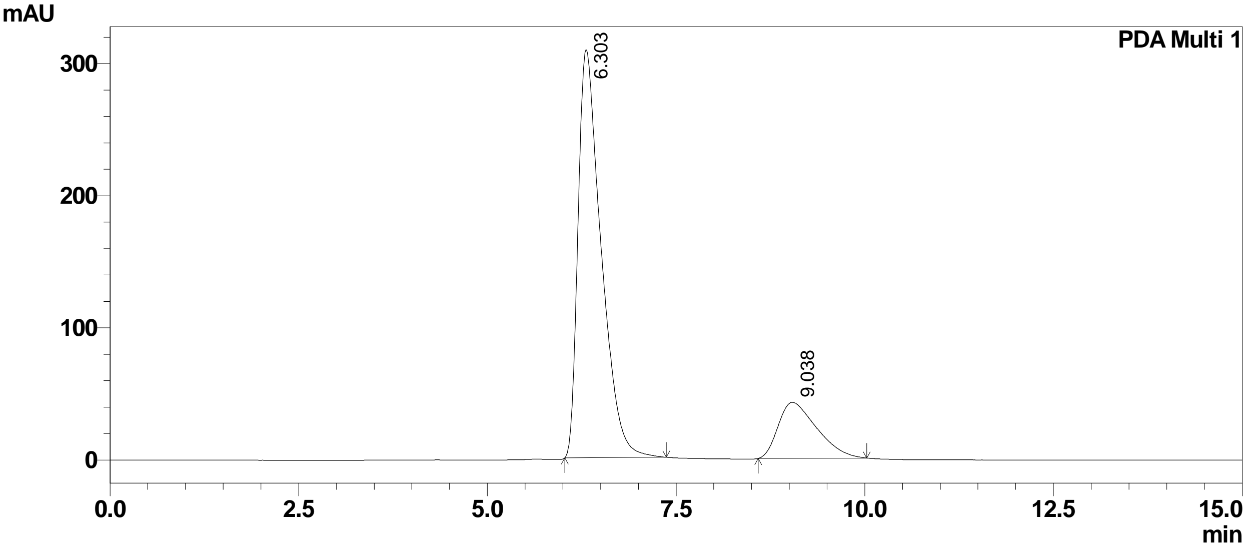

1 PDA Multi 1/280nm 4nm

#### PeakTable

**PDA Ch1 280nm 4nm**

| Peak# | Ret. Time | Area | Height | Area % |
|---|---|---|---|---|
| 1 | 6.303 | 6558890 | 308728 | 81.395 |
| 2 | 9.038 | 1499248 | 42326 | 18.605 |
| Total | | 8058138 | 351055 | 100.000 |

### D:\ALC-04\2023\OCT-2023\19102023 G02.lcd

Sai
make it better together

**Acquired by : VJ**
**Sample Name : 105604-001-064-ISOMER2**
**Sample ID : ATMEDU22023-446224**
**Vail # : 24**
**Injection Volume : 10 uL**
**Data File Name : 19102023 G02.lcd**
**Method File Name : CHIRAL-MET-A.lcm**
**Report File Name : Default.lcr**
**Data Acquired : 10/19/2023 10:13:04 AM**
**Description : Column:: CHIRALPAK- IG ( (250 x 4.6mm,5µm)**
**Mobile Phase A: MeOH**
**A:100 %**
**Flow : 1.0 ml/min**
**COLUMN ID: PDA : IG-011**
**PUR REF :436680**

**105604-001-064-ISOMER2 D:\ALC-04\2023\OCT-2023\19102023 G02.lcd**

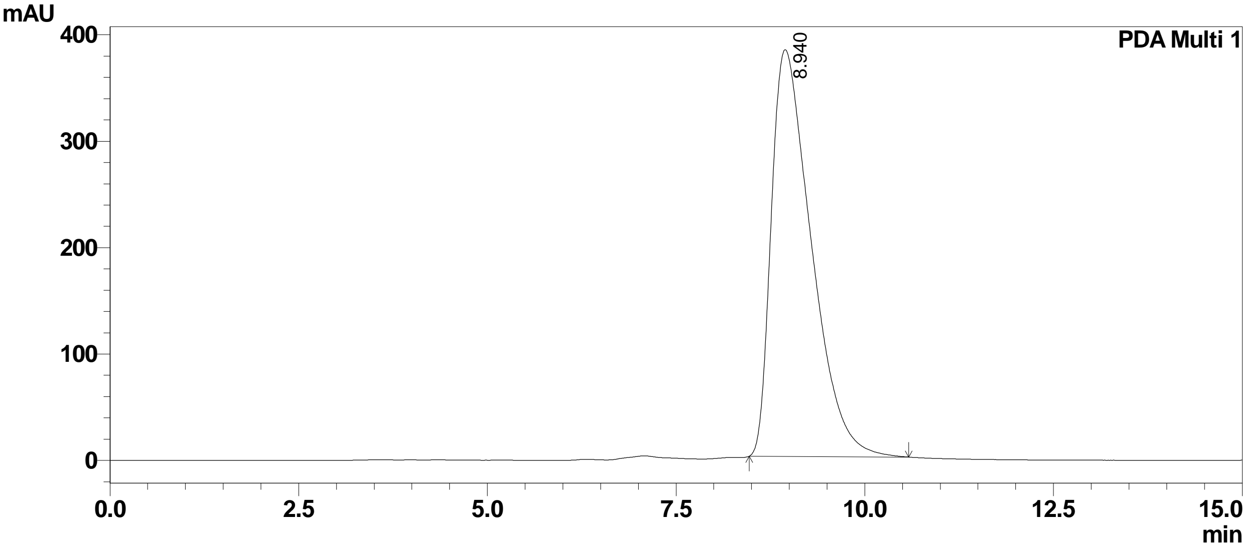

1 PDA Multi 1/280nm 4nm

#### PeakTable

**PDA Ch1 280nm 4nm**

| Peak# | Ret. Time | Area | Height | Area % |
| --- | --- | --- | --- | --- |
| 1 | 8.940 | 14099135 | 382144 | 100.000 |
| Total | | 14099135 | 382144 | 100.000 |

105604-001-057-ISOMER2{ATMEDU22023-439519}
1H DMSO-D6
17-10-2023(002)

Sai Make it better together

**Current Data Parameters**

| | |
|---|---|
| NAME | 439519 |
| EXPNO | 1 |
| PROCNO | 1 |

**F2 - Acquisition Parameters**

| | | |
|---|---|---|
| Date_ | 20231017 | |
| Time | 11.26 | h |
| INSTRUM | Avance Neo Nanobay 400MHz | |
| PROBHD | Z163739_0392 ( | |
| PULPROG | zg30 | |
| TD | 65536 | |
| SOLVENT | DMSO | |
| NS | 32 | |
| DS | 0 | |
| SWH | 8620.689 | Hz |
| FIDRES | 0.263083 | Hz |
| AQ | 3.8010881 | sec |
| RG | 101 | |
| DW | 58.000 | usec |
| DE | 13.14 | usec |
| TE | 300.0 | K |
| D1 | 1.00000000 | sec |
| TD0 | 1 | |
| SFO1 | 400.3024719 | MHz |
| NUC1 | 1H | |
| P0 | 2.67 | usec |
| P1 | 8.00 | usec |
| PLW1 | 23.41300011 | W |

**F2 - Processing parameters**

| | | |
|---|---|---|
| SI | 65536 | |
| SF | 400.3000025 | MHz |
| WDW | EM | |
| SSB | 0 | |
| LB | 0.30 | Hz |
| GB | 0 | |
| PC | 1.00 | |

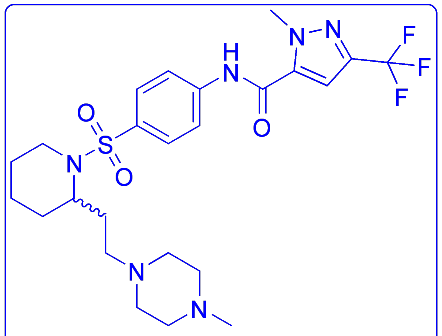

**ABS-025**

Chemical Formula: $C_{24}H_{33}F_3N_6O_3S$
Exact Mass: 542.23

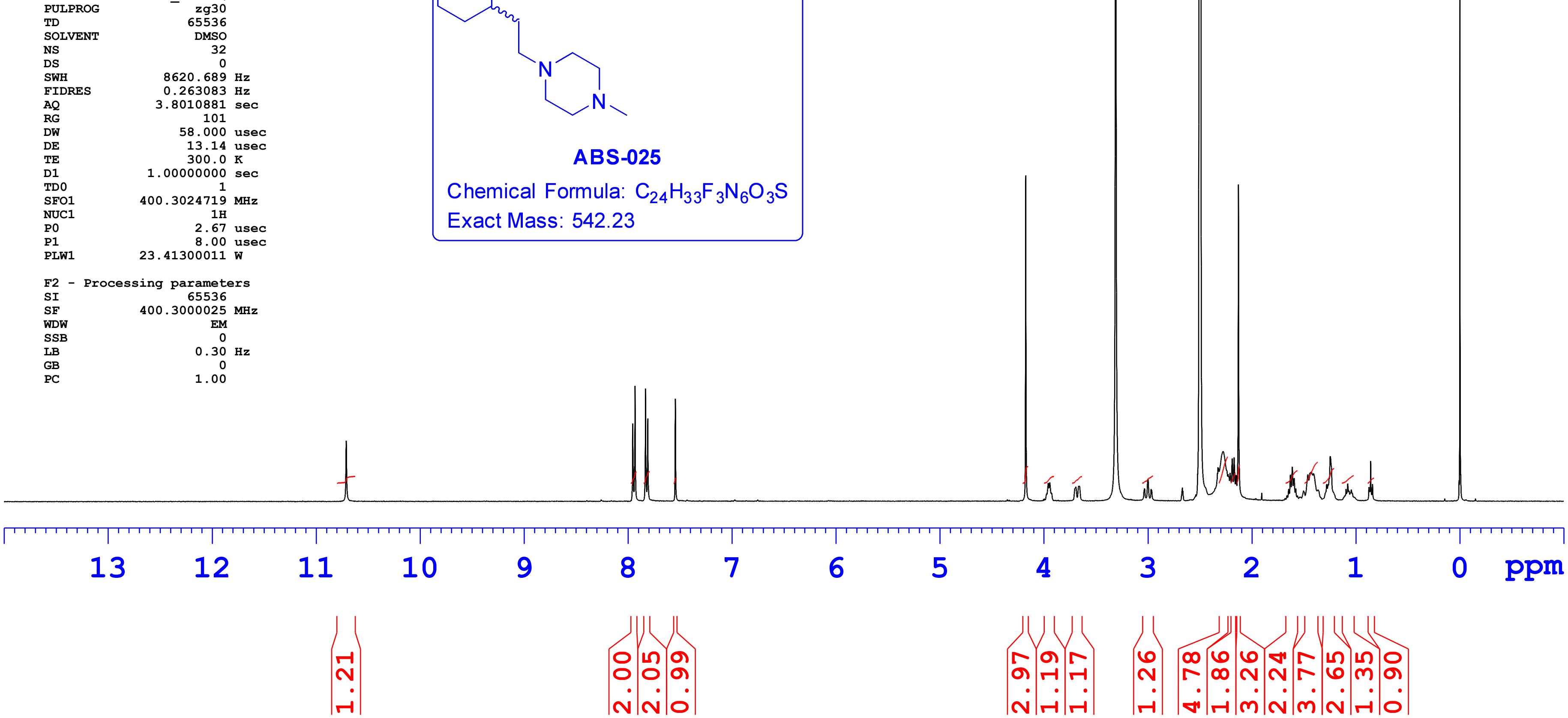

CCC-853-108710-001-018-ISOMER-2{ATMEDU22025-765340}
13C IN DMSO-d6
FILE NO 191125BM091
BRUKER 400MHz
AMC-NMR-009

Sai Make it better together

**Current Data Parameters**

| | |
|---|---|
| NAME | 191125BM091-750918 |
| EXPNO | 10 |
| PROCNO | 1 |

**F2 - Acquisition Parameters**

| | | |
|---|---|---|
| Date_ | 20251120 | |
| Time | 4.55 | h |
| INSTRUM | Avance | |
| PROBHD | Z163739_1187 | |
| PULPROG | zgpg30 | |
| TD | 65536 | |
| SOLVENT | DMSO | |
| NS | 2000 | |
| DS | 4 | |
| SWH | 23809.524 | Hz |
| FIDRES | 0.726609 | Hz |
| AQ | 1.3762560 | sec |
| RG | 101 | |
| DW | 21.000 | usec |
| DE | 6.50 | usec |
| TE | 298.2 | K |
| D1 | 2.00000000 | sec |
| D11 | 0.03000000 | sec |
| TD0 | 1 | |
| SFO1 | 100.6731249 | MHz |
| NUC1 | 13C | |
| P0 | 2.67 | usec |
| P1 | 8.00 | usec |
| PLW1 | 104.70000000 | W |
| SFO2 | 400.3316013 | MHz |
| NUC2 | 1H | |
| CPDPRG2 | waltz65 | |
| PCPD2 | 90.00 | usec |
| PLW2 | 24.17200000 | W |
| PLW12 | 0.19099000 | W |
| PLW13 | 0.09606600 | W |

**F2 - Processing parameters**

| | | |
|---|---|---|
| SI | 32768 | |
| SF | 100.6631087 | MHz |
| WDW | EM | |
| SSB | 0 | |
| LB | 1.00 | Hz |
| GB | 0 | |
| PC | 1.40 | |

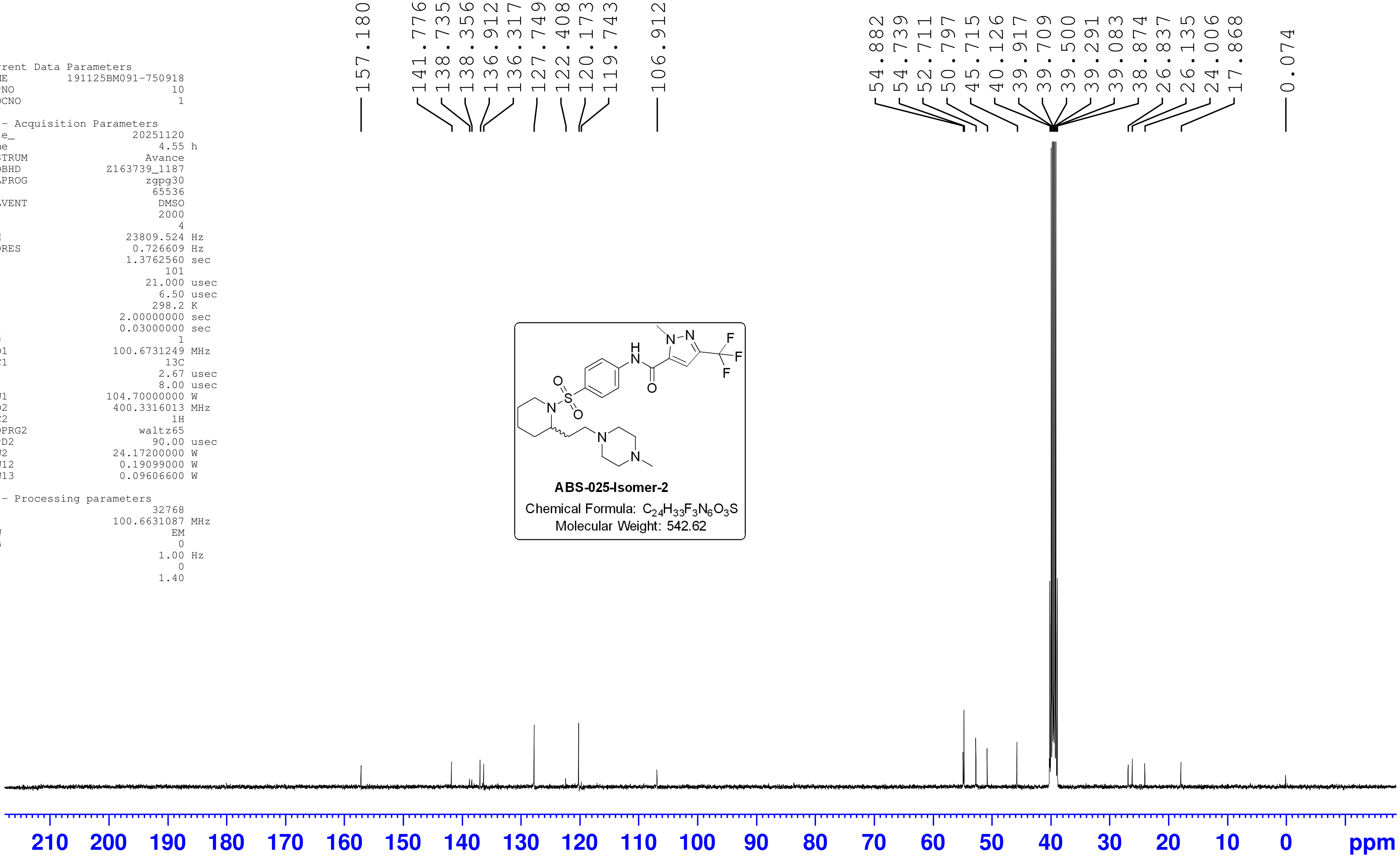

**ABS-025-Isomer-2**

Chemical Formula: $C_{24}H_{33}F_3N_6O_3S$
Molecular Weight: 542.62

16102023_163A Sm (Mn, 3x3)

3: Diode Array
Range: 5.861e+1

| Time | Height | Area | Area% |
| --- | --- | --- | --- |
| 1.17 | 58362592 | 1639460.00 | 98.97 |
| 1.38 | 879475 | 17090.08 | 1.03 |

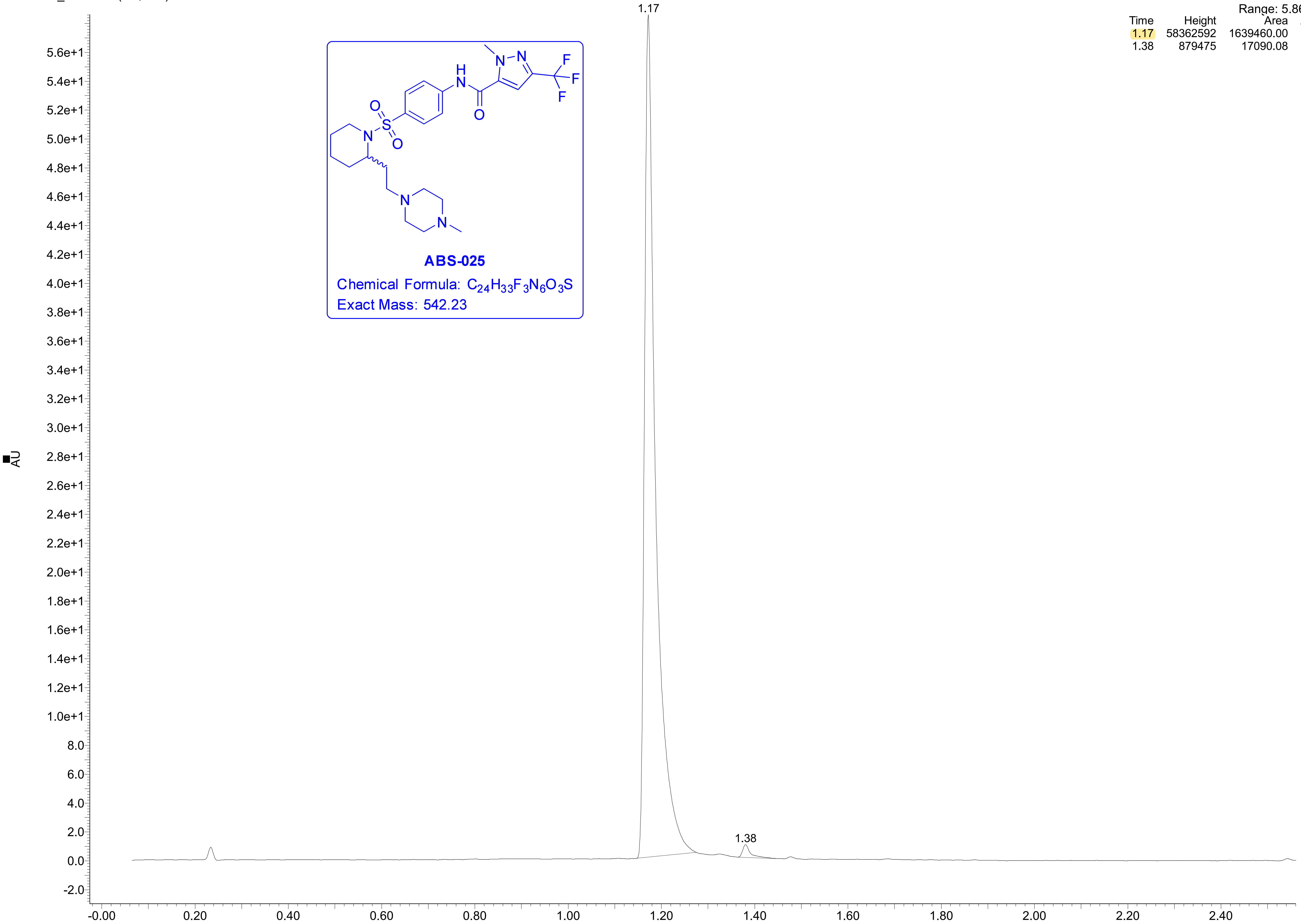

**ABS-025**

Chemical Formula: $C_{24}H_{33}F_3N_6O_3S$
Exact Mass: 542.23

16102023_163A

1: Scan ES+
TIC
1.28e8

Column: CORTECS UPLC C18 (3X30mm, 1.6µm)
Mobile Phase: A: 0.05% TFA in Water
B: 0.05% TFA in ACN
T/B%:0/2,0.1/2,1.4/98,2/98,2.05/2,2.5/2.
Flow rate: 0.850mL/min, Column Oven Temp. 45°c

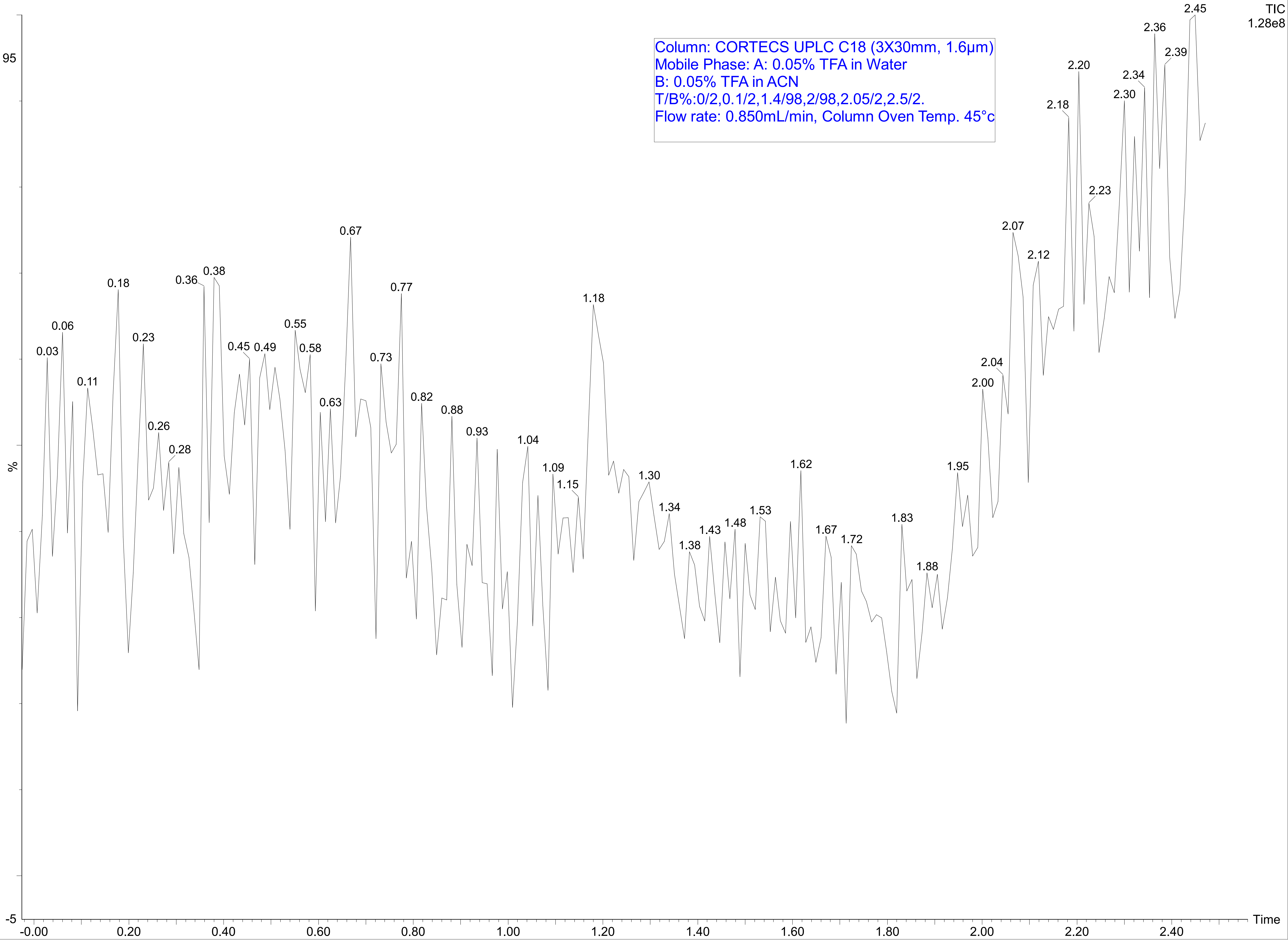

16102023_163A 114 (1.210)

1: Scan ES+
2.74e7

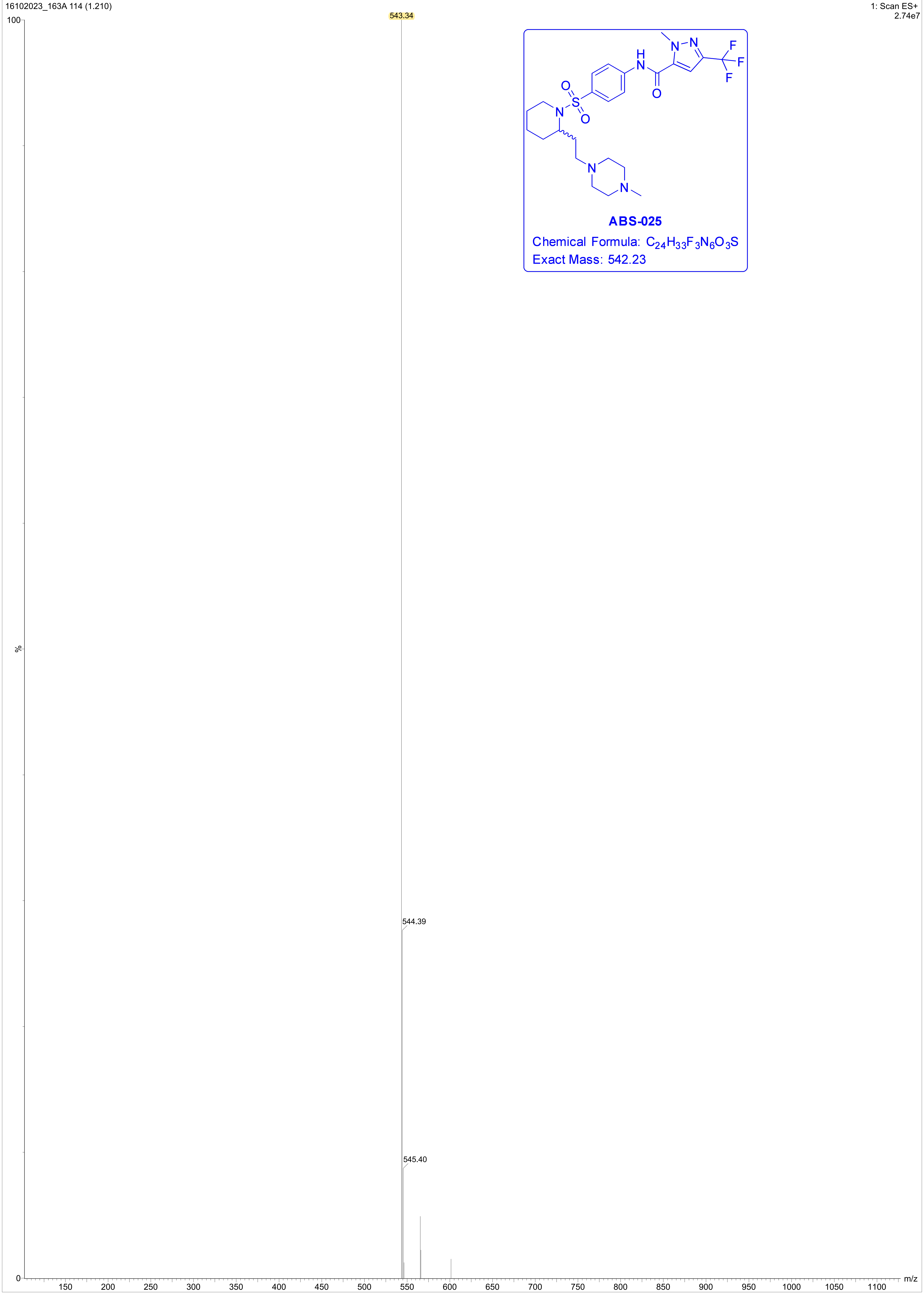

**ABS-025**

Chemical Formula: $C_{24}H_{33}F_3N_6O_3S$

Exact Mass: 542.23

### SAI LIFE SCIENCE LTD

#### HPLC REPORT

Sample Name :- 105604-001-057-ISOMER2
Sample Type : ATR
TRFNo : ATMEDU22023-439516

Vial: 1:F,6
Injection #: 1
Injection Volume: 0.60 ul
Run Time: 11.0 Minutes
Date Acquired: 16-10-2023 22:07:20 IST
Date Processed: 16-10-2023 22:20:33 IST

Acquired By: MCAnalyst
Sample Set Name: 13102023 FA
Acq. Method Set: Fa Bakerbond 11 min
Processing Method: 16102023
Channel Name: PDA Max Plot 190.0 - 800.0
Proc. Chnl. Descr.: PDA Spectrum PDA MaxPlot

Column: Bakerbond 1.8um C18 100 mm X 2.1 mm
Mobile Phase A: 0.05% FA in Water
Mobile Phase B: 0.05% FA in Acetonitrile
Colum Temperature: 40°C
Flow Rate: 0.5 mL/ min
Gradient: 0/5, 1/5, 6/95, 8.5/95, 8.8/5, 11/5
Diluent: ACN : Water
Instrument ID: AMC-UPLC-07

**Auto-Scaled Chromatogram**

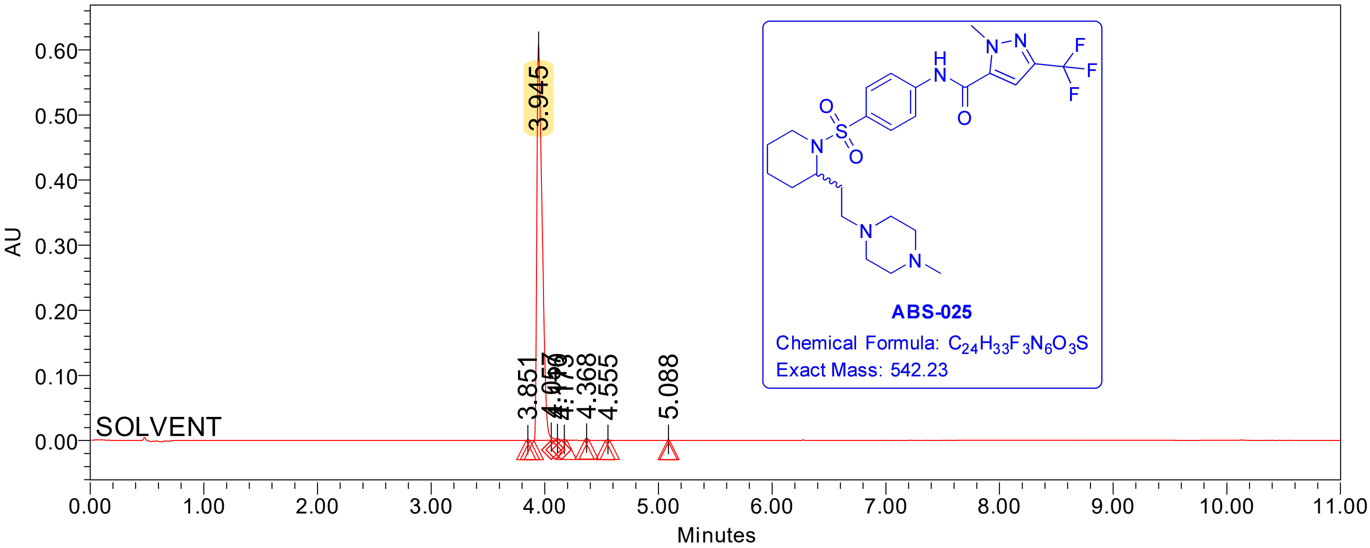

PDA Result Table

| | RT | Area (µV*sec) | % Area |
|---|---|---|---|
| 1 | 3.851 | 1313 | 0.07 |
| 2 | 5.088 | 887 | 0.04 |
| 3 | 3.945 | 1962878 | 98.95 |
| 4 | 4.057 | 6818 | 0.34 |
| 5 | 4.110 | 5409 | 0.27 |

| | RT | Area (µV*sec) | % Area |
|---|---|---|---|
| 6 | 4.173 | 1484 | 0.07 |
| 7 | 4.368 | 3680 | 0.19 |
| 8 | 4.555 | 1191 | 0.06 |

Sai
make it better together

**D:\2023\HPLC-05\DATA\OCT-2023\17102023  G03.lcd**

**Acquired by : vj**
**Sample Name : 105604-001-057-ISOMER2**
**Sample ID : ATMEDU22023-439517**
**Vail # : 44**
**Injection Volume : 5 uL**
**Data File Name : 17102023  G03.lcd**
**Method File Name : Chiral-Met-B 30%_1.0 ml.lcm**
**Report File Name : Default.lcr**
**Data Acquired : 10/17/2023  11:17:05 AM**
**Description : COLUMN :  CHIRALPAK IK (250 X4.6mm,5µm)**
**Mobile phase  A: 0.1% IPAMINE in HEXANE**
**Mobile phase  B:  ETOH/MEOH**
**A:B: 70:30**
**FLOW : 2.0ml/min**
**PDA  :IK**
**Pur ref :426920**

**105604-001-057-ISOMER2 D:\2023\HPLC-05\DATA\OCT-2023\17102023  G03.lcd**

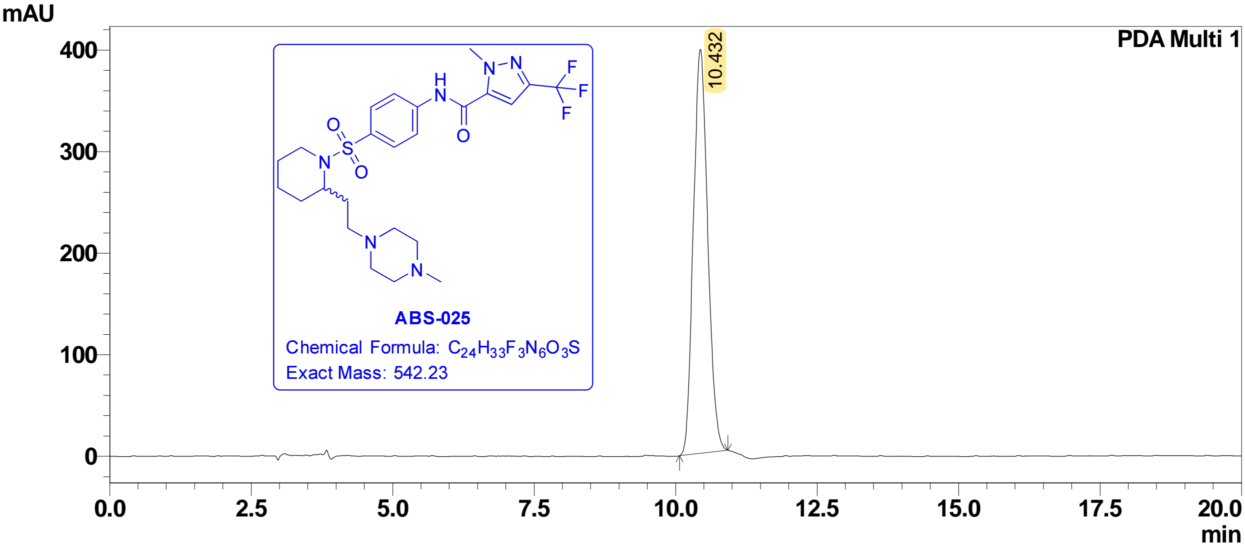

1 PDA Multi 1/280nm 4nm

**PeakTable**

**PDA Ch1 280nm 4nm**

| Peak# | Ret. Time | Area | Height | Area % |
| --- | --- | --- | --- | --- |
| 1 | 10.432 | 7036375 | 397650 | 100.000 |
| Total | | 7036375 | 397650 | 100.000 |

Sai
make it better together

**D:\2023\HPLC-05\DATA\OCT-2023\17102023  G01.lcd**

**Acquired by : vj**<br>
**Sample Name : 105604-001-057-ISOMER1 & 2**<br>
**Sample ID : ATMEDU22023-439505**<br>
**Vail # : 42**<br>
**Injection Volume : 5 uL**<br>
**Data File Name : 17102023  G01.lcd**<br>
**Method File Name : Chiral-Met-B 30%_1.0 ml.lcm**<br>
**Report File Name : Default.lcr**<br>
**Data Acquired : 10/17/2023  10:36:19 AM**<br>
**Description : COLUMN :  CHIRALPAK IK (250 X4.6mm,5µm)**<br>
**Mobile phase  A: 0.1% IPAMINE in HEXANE**<br>
**Mobile phase  B:  ETOH/MEOH**<br>
**A:B: 70:30**<br>
**FLOW : 2.0ml/min**<br>
**PDA  :IK**<br>
**Pur ref :426920**

**105604-001-057-ISOMER1 & 2 D:\2023\HPLC-05\DATA\OCT-2023\17102023  G01.lcd**

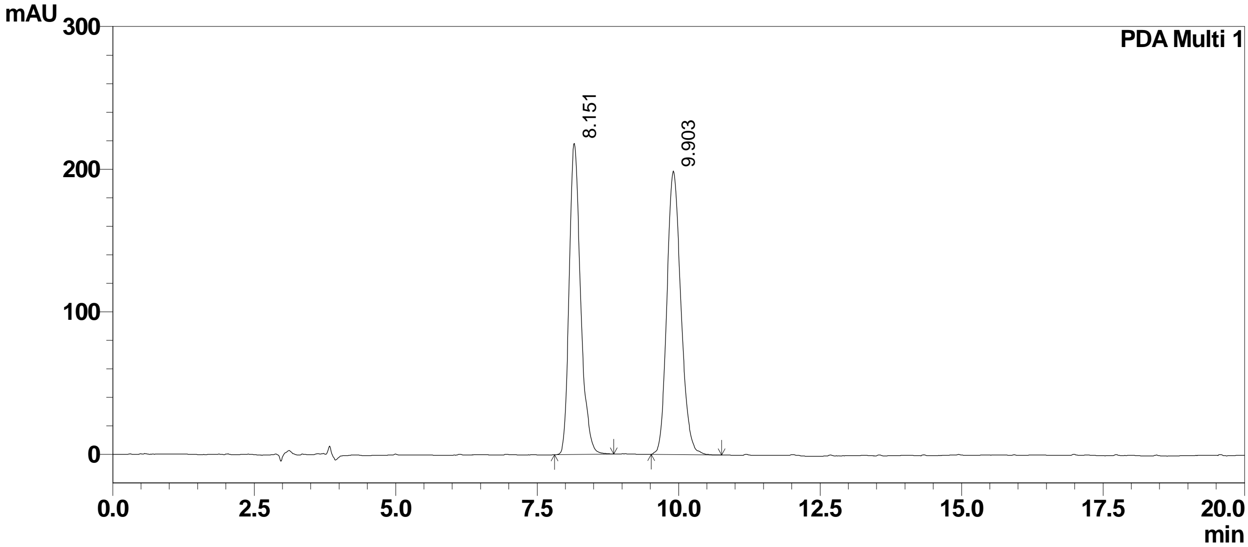

1   PDA Multi 1/281nm 4nm

**PeakTable**

**PDA Ch1 281nm 4nm**

| Peak# | Ret. Time | Area | Height | Area % |
| --- | --- | --- | --- | --- |
| 1 | 8.151 | 3058941 | 218231 | 47.257 |
| 2 | 9.903 | 3414102 | 198738 | 52.743 |
| Total | | 6473044 | 416969 | 100.000 |

Sai
make it better together

**D:\2023\HPLC-05\DATA\OCT-2023\17102023  G01.lcd**

**Acquired by : vj**
**Sample Name : 105604-001-057-ISOMER1 & 2**
**Sample ID : ATMEDU22023-439505**
**Vail # : 42**
**Injection Volume : 5 uL**
**Data File Name : 17102023  G01.lcd**
**Method File Name : Chiral-Met-B 30%_1.0 ml.lcm**
**Report File Name : Default.lcr**
**Data Acquired : 10/17/2023  10:36:19 AM**
**Description : COLUMN :  CHIRALPAK IK (250 X4.6mm,5µm)**
**Mobile phase  A: 0.1% IPAMINE in HEXANE**
**Mobile phase  B:  ETOH/MEOH**
**A:B: 70:30**
**FLOW : 2.0ml/min**
**PDA  :IK**
**Pur ref :426920**

**105604-001-057-ISOMER1 & 2 D:\2023\HPLC-05\DATA\OCT-2023\17102023  G01.lcd**

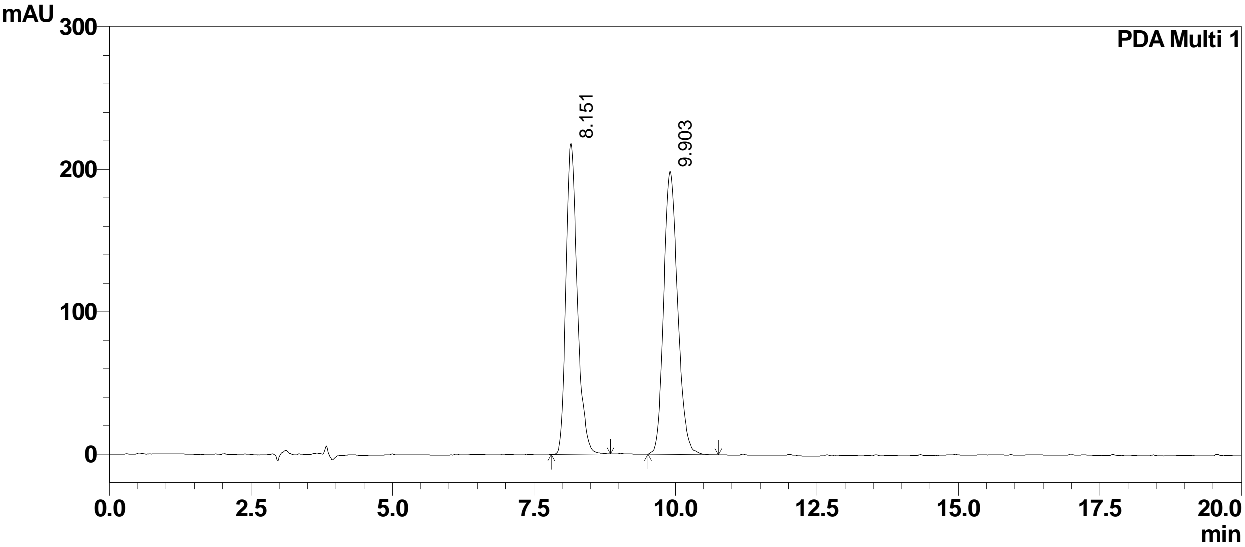

1  PDA Multi 1/281nm 4nm

**PeakTable**

**PDA Ch1 281nm 4nm**

| Peak# | Ret. Time | Area | Height | Area % |
| --- | --- | --- | --- | --- |
| 1 | 8.151 | 3058941 | 218231 | 47.257 |
| 2 | 9.903 | 3414102 | 198738 | 52.743 |
| Total | | 6473044 | 416969 | 100.000 |

Sai
make it better together

**D:\2023\HPLC-05\DATA\OCT-2023\17102023  G02.lcd**

**Acquired by : vj**<br>
**Sample Name : 105604-001-057-ISOMER1**<br>
**Sample ID : ATMEDU22023-439505**<br>
**Vail # : 43**<br>
**Injection Volume : 5 uL**<br>
**Data File Name : 17102023  G02.lcd**<br>
**Method File Name : Chiral-Met-B 30%_1.0 ml.lcm**<br>
**Report File Name : Default.lcr**<br>
**Data Acquired : 10/17/2023  11:00:04 AM**<br>
**Description : COLUMN :  CHIRALPAK IK (250 X4.6mm,5µm)**<br>
**Mobile phase  A: 0.1% IPAMINE in HEXANE**<br>
**Mobile phase  B:  ETOH/MEOH**<br>
**A:B: 70:30**<br>
**FLOW : 2.0ml/min**<br>
**PDA  :IK**<br>
**Pur ref :426920**

**105604-001-057-ISOMER1 D:\2023\HPLC-05\DATA\OCT-2023\17102023  G02.lcd**

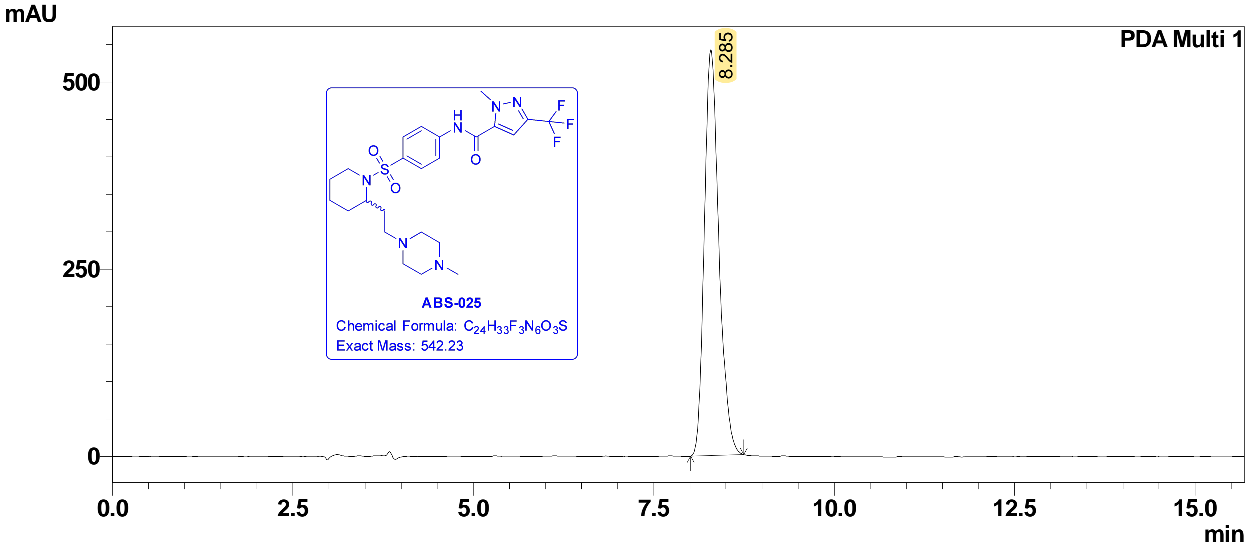

1   PDA Multi 1/280nm 4nm

**PeakTable**

**PDA Ch1 280nm 4nm**

| Peak# | Ret. Time | Area | Height | Area % |
| --- | --- | --- | --- | --- |
| 1 | 8.285 | 7644945 | 542243 | 100.000 |
| Total | | 7644945 | 542243 | 100.000 |

CCC-853-108710-001-018-ISOMER_2 #541 RT: 2.88 AV: 1 SM: 11G NL: 7.37E8
T: FTMS + p ESI Full ms [400.0000-700.0000]

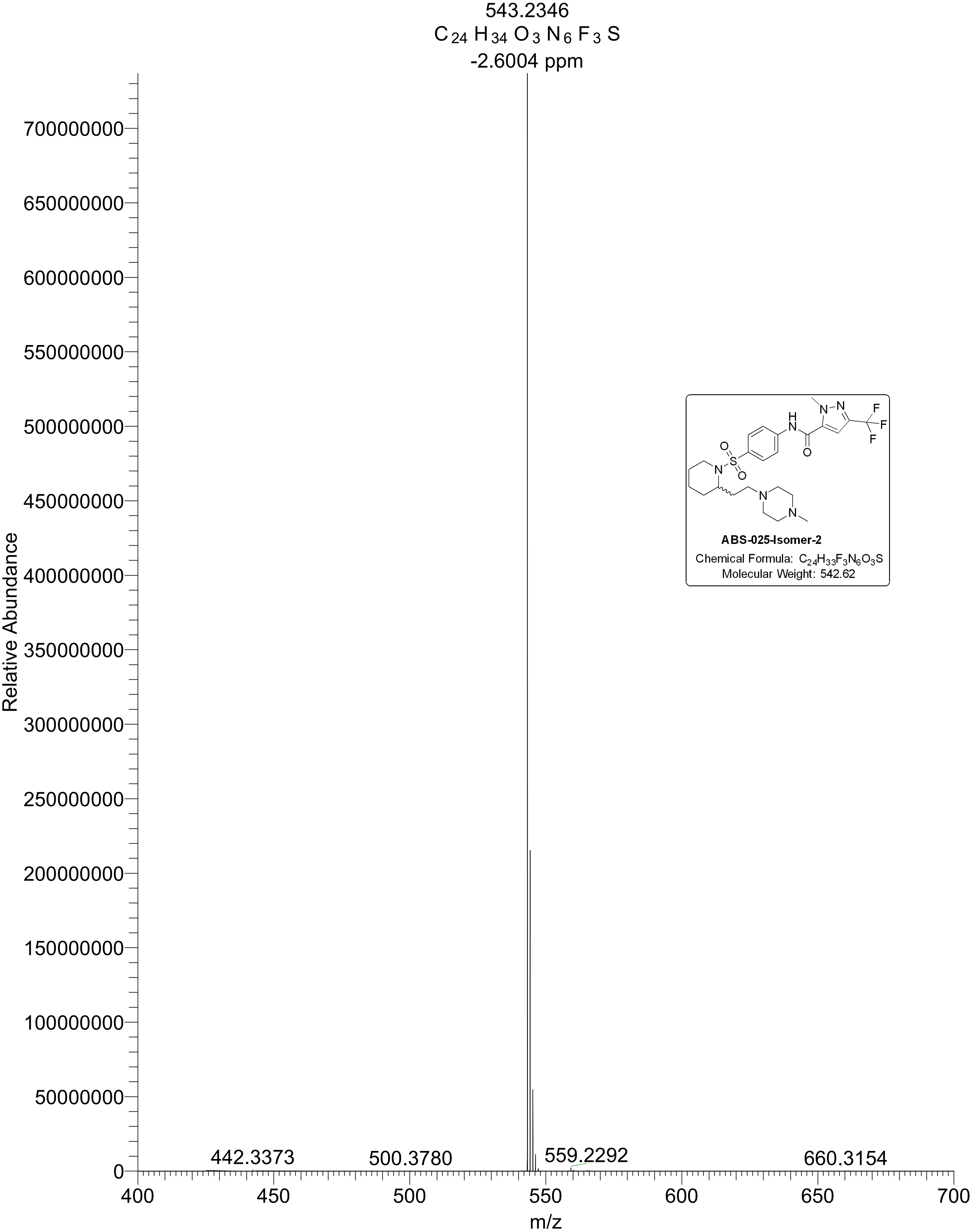

CCC-853-108710-001-018-ISOMER_2 #541 RT: 2.88 AV: 1 SM: 11G NL: 7.37E8
T: FTMS + p ESI Full ms [400.0000-700.0000]

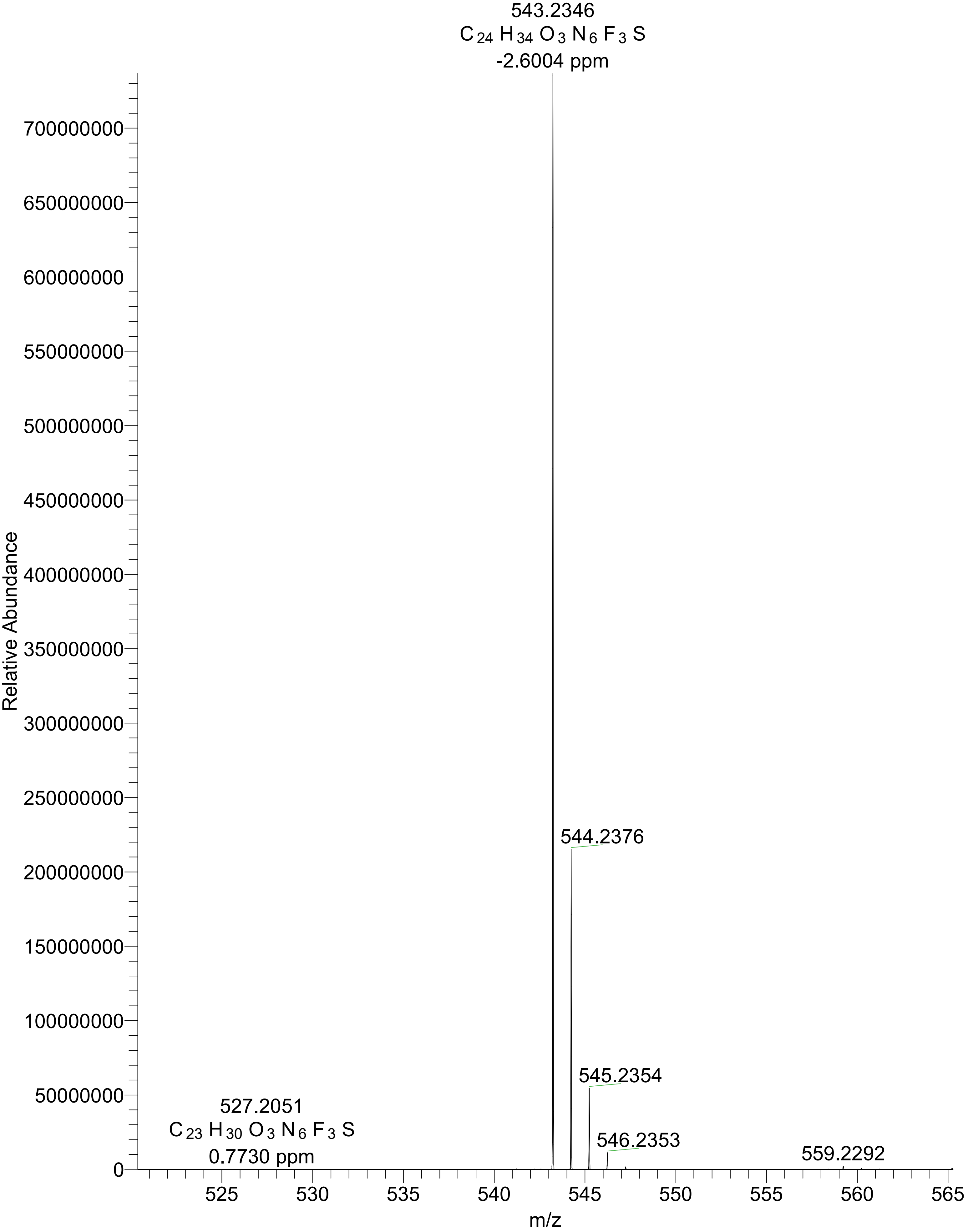

105604-001-057-ISOMER1{ATMEDU22023-439507}
1H DMSO-D6
17-10-2023(004)

**Current Data Parameters**

| | |
|---|---|
| NAME | 439507 |
| EXPNO | 1 |
| PROCNO | 1 |

**F2 - Acquisition Parameters**

| | | |
|---|---|---|
| Date_ | 20231017 | |
| Time | 11.34 | h |
| INSTRUM | Avance Neo Nanobay 400MHz | |
| PROBHD | Z163739_0392 ( | |
| PULPROG | zg30 | |
| TD | 65536 | |
| SOLVENT | DMSO | |
| NS | 32 | |
| DS | 0 | |
| SWH | 8620.689 | Hz |
| FIDRES | 0.263083 | Hz |
| AQ | 3.8010881 | sec |
| RG | 101 | |
| DW | 58.000 | usec |
| DE | 13.14 | usec |
| TE | 299.4 | K |
| D1 | 1.00000000 | sec |
| TD0 | 1 | |
| SFO1 | 400.3024719 | MHz |
| NUC1 | 1H | |
| P0 | 2.67 | usec |
| P1 | 8.00 | usec |
| PLW1 | 23.41300011 | W |

**F2 - Processing parameters**

| | | |
|---|---|---|
| SI | 65536 | |
| SF | 400.3000025 | MHz |
| WDW | EM | |
| SSB | 0 | |
| LB | 0.30 | Hz |
| GB | 0 | |
| PC | 1.00 | |

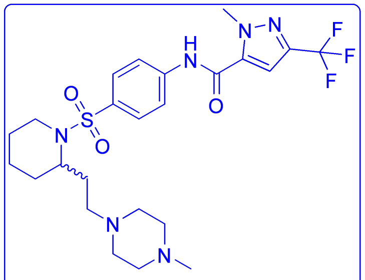

**ABS-025**

Chemical Formula: $C_{24}H_{33}F_3N_6O_3S$
Exact Mass: 542.23

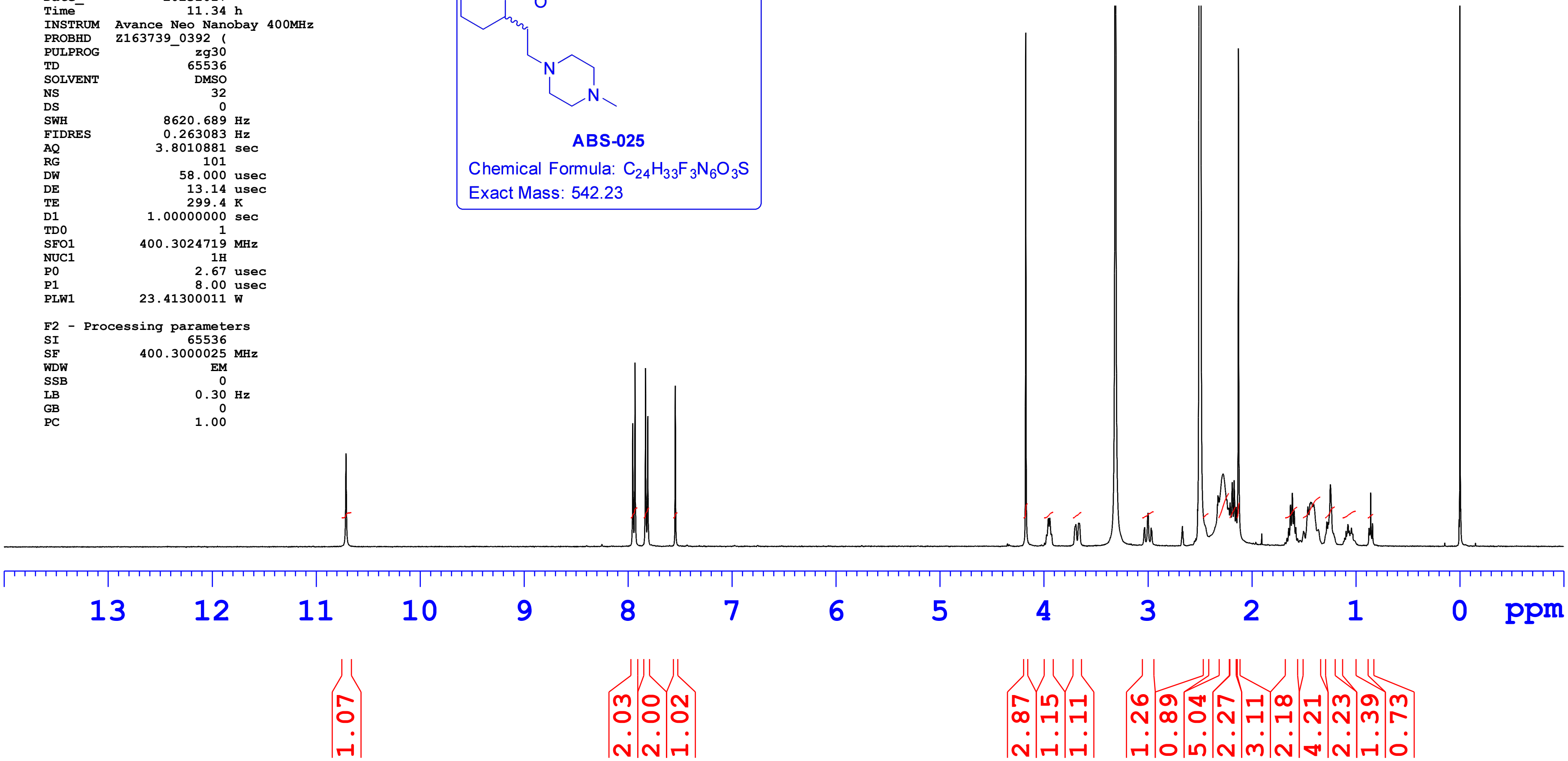

Sai
Make it better together

CCC-853-108710-001-018-ISOMER-1{ATMEDU22025-765321}
13C IN DMSO-d6
FILE NO 191125BM092
BRUKER 400MHz
AMC-NMR-009

Sai Make it better together

| Current Data Parameters | |
|---|---|
| NAME | 191125BM092-750922 |
| EXPNO | 10 |
| PROCNO | 1 |

| F2 - Acquisition Parameters | | |
|---|---|---|
| Date_ | 20251120 | |
| Time | 6.55 | h |
| INSTRUM | Avance | |
| PROBHD | Z163739_1187 | |
| PULPROG | zgpg30 | |
| TD | 65536 | |
| SOLVENT | DMSO | |
| NS | 2000 | |
| DS | 4 | |
| SWH | 23809.524 | Hz |
| FIDRES | 0.726609 | Hz |
| AQ | 1.3762560 | sec |
| RG | 101 | |
| DW | 21.000 | usec |
| DE | 6.50 | usec |
| TE | 298.2 | K |
| D1 | 2.00000000 | sec |
| D11 | 0.03000000 | sec |
| TD0 | 1 | |
| SFO1 | 100.6731249 | MHz |
| NUC1 | 13C | |
| P0 | 2.67 | usec |
| P1 | 8.00 | usec |
| PLW1 | 104.70000000 | W |
| SFO2 | 400.3316013 | MHz |
| NUC2 | 1H | |
| CPDPRG2 | waltz65 | |
| PCPD2 | 90.00 | usec |
| PLW2 | 24.17200000 | W |
| PLW12 | 0.19099000 | W |
| PLW13 | 0.09606600 | W |

| F2 - Processing parameters | | |
|---|---|---|
| SI | 32768 | |
| SF | 100.6631088 | MHz |
| WDW | EM | |
| SSB | 0 | |
| LB | 1.00 | Hz |
| GB | 0 | |
| PC | 1.40 | |

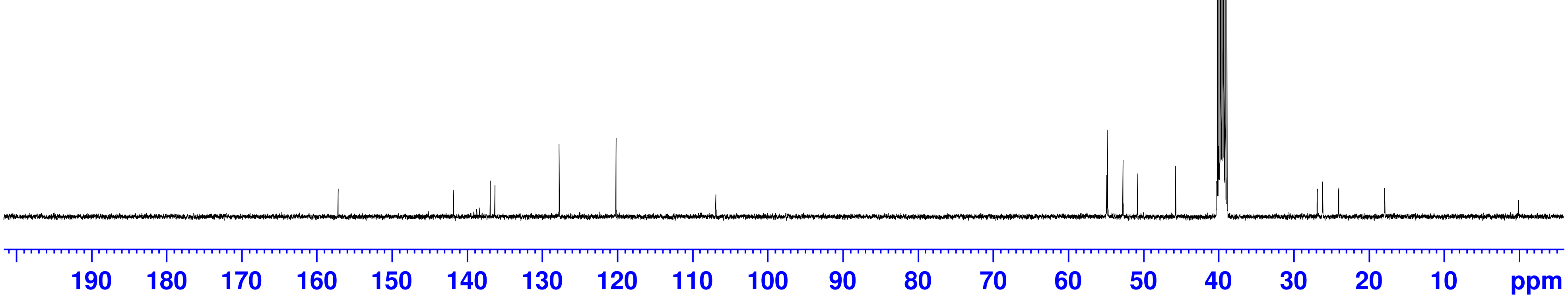

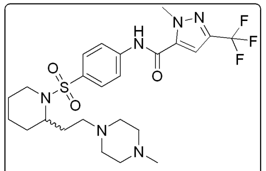

**ABS-025-Isomer-1**
Chemical Formula: $C_{24}H_{33}F_3N_6O_3S$
Molecular Weight: 542.62

16102023_164A

3: Diode Array
Range: 7.735e+1

| Time | Height | Area | Area% |
|---|---|---|---|
| 1.17 | 77168288 | 2065499.25 | 99.60 |
| 1.38 | 749947 | 8334.29 | 0.40 |

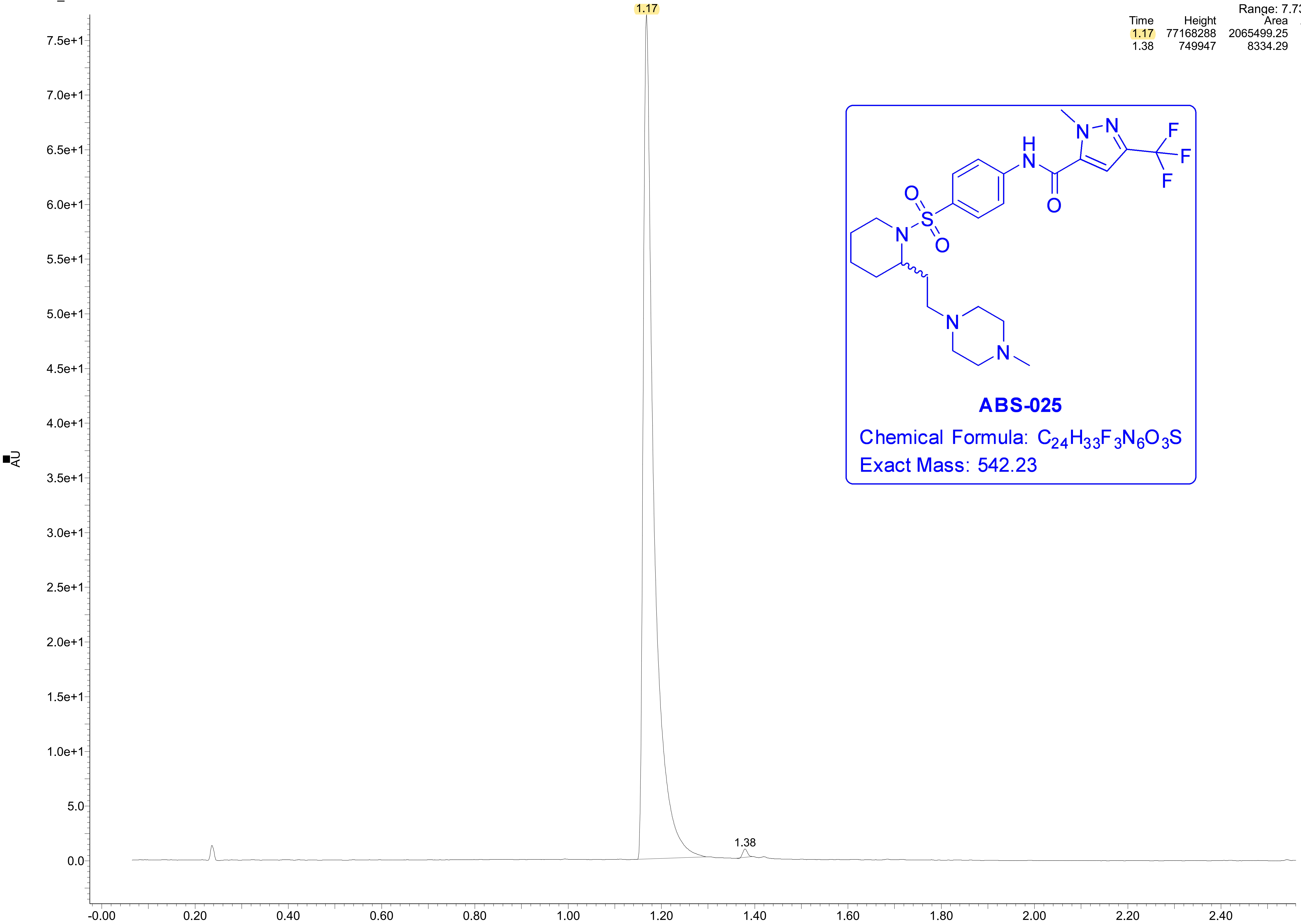

**ABS-025**

Chemical Formula: $C_{24}H_{33}F_3N_6O_3S$
Exact Mass: 542.23

16102023_164A

1: Scan ES+
TIC
1.25e8

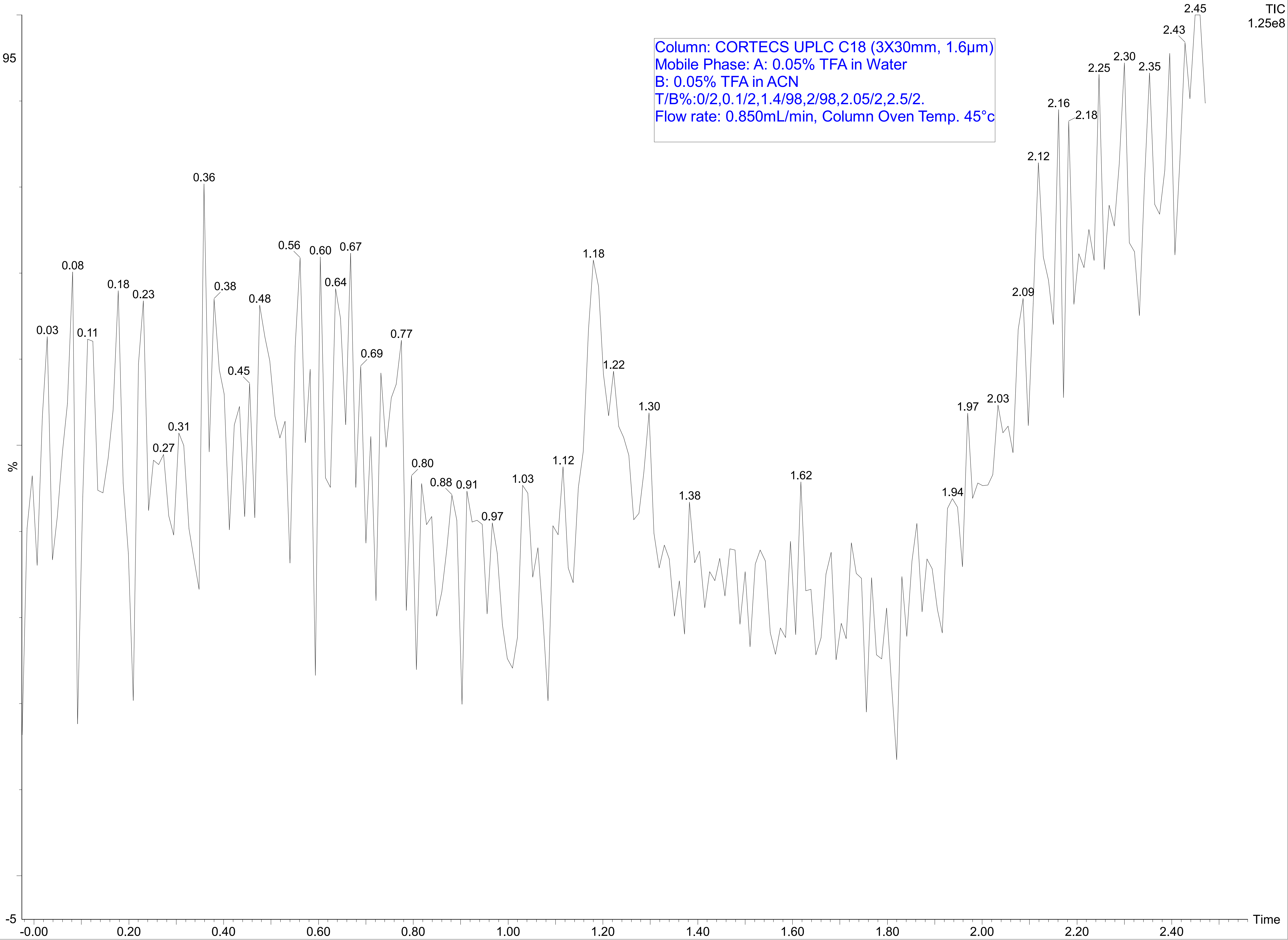

Column: CORTECS UPLC C18 (3X30mm, 1.6µm)
Mobile Phase: A: 0.05% TFA in Water
B: 0.05% TFA in ACN
T/B%:0/2,0.1/2,1.4/98,2/98,2.05/2,2.5/2.
Flow rate: 0.850mL/min, Column Oven Temp. 45°c

**Sample ID:105604-001-057-ISOMER1**
**TRF NO:ATMEDU22023-439506**
**Vial NO:2:B,6**

**Sai Life Sciences Limited**
**LCMS REPORT**

**Date of Analysis:16-Oct-2023 19:48:30**
**Instrument ID: AMC-LCMS-18**

16102023_164A 113 (1.199)

1: Scan ES+
2.87e7

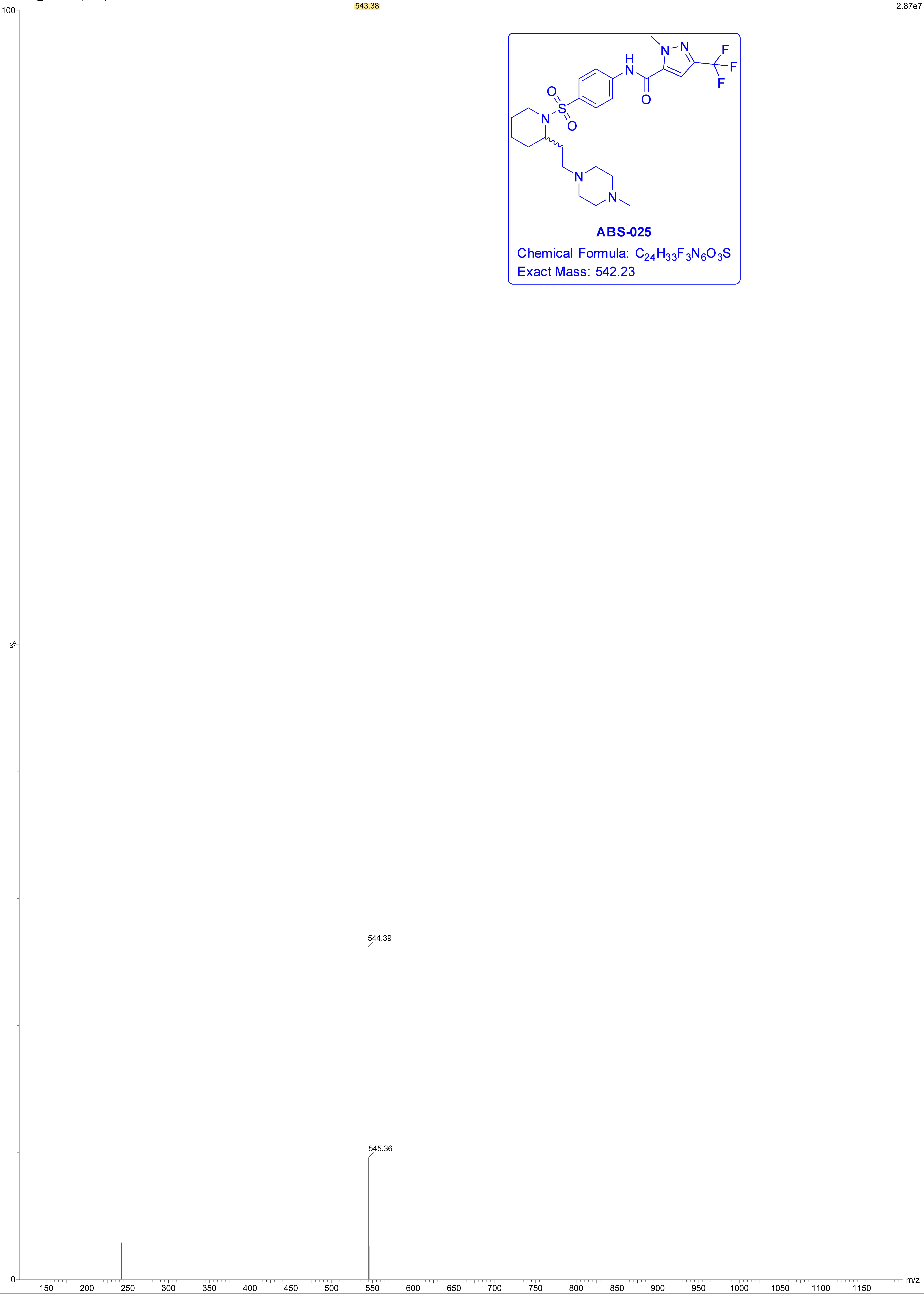

### SAI LIFE SCIENCE LTD

#### HPLC REPORT

Sample Name :- 105604-001-057-ISOMER1
Sample Type : ATR
TRFNo : ATMEDU22023-439504

| | |
|---|---|
| Vial: | 1:F,7 |
| Injection #: | 1 |
| Injection Volume: | 0.60 ul |
| Run Time: | 11.0 Minutes |
| Date Acquired: | 16-10-2023 22:19:10 IST |
| Date Processed: | 17-10-2023 06:55:21 IST |

| | |
|---|---|
| Acquired By: | MCAnalyst |
| Sample Set Name: | 13102023 FA |
| Acq. Method Set: | Fa Bakerbond 11 min |
| Processing Method: | B3 |
| Channel Name: | PDA Max Plot 190.0 - 800.0 @2 |
| Proc. Chnl. Descr.: | PDA Spectrum PDA MaxPlot |

Column: Bakerbond 1.8um C18 100 mm X 2.1 mm
Mobile Phase A: 0.05% FA in Water
Mobile Phase B: 0.05% FA in Acetonitrile
Colum Temperature: 40°C
Flow Rate: 0.5 mL/ min
Gradient: 0/5, 1/5, 6/95, 8.5/95, 8.8/5, 11/5
Diluent: ACN : Water
Instrument ID: AMC-UPLC-07

**Auto-Scaled Chromatogram**

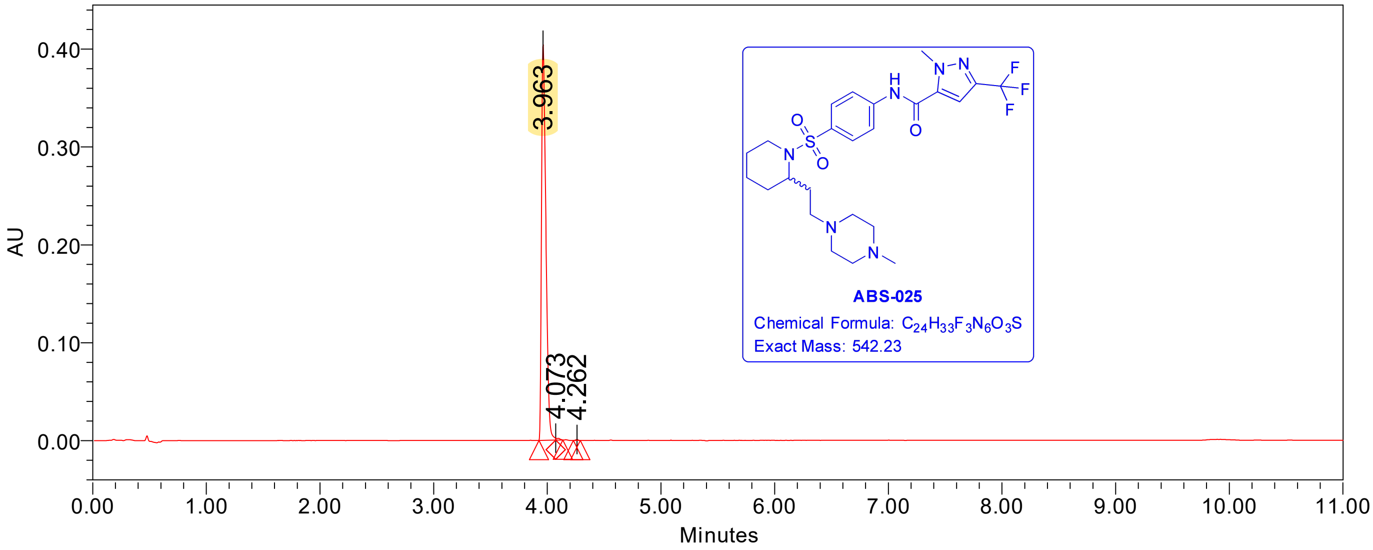

PDA Result Table

| | RT | Area (µV*sec) | % Area |
|---|---|---|---|
| 1 | 3.963 | 1092445 | 99.48 |
| 2 | 4.073 | 4540 | 0.41 |
| 3 | 4.262 | 1220 | 0.11 |

Sai
make it better together

**D:\2023\HPLC-05\DATA\OCT-2023\17102023 G01.lcd**

**Acquired by : vj**
**Sample Name : 105604-001-057-ISOMER1 & 2**
**Sample ID : ATMEDU22023-439505**
**Vail # : 42**
**Injection Volume : 5 uL**
**Data File Name : 17102023 G01.lcd**
**Method File Name : Chiral-Met-B 30%_1.0 ml.lcm**
**Report File Name : Default.lcr**
**Data Acquired : 10/17/2023 10:36:19 AM**
**Description : COLUMN : CHIRALPAK IK (250 X4.6mm,5µm)**
**Mobile phase A: 0.1% IPAMINE in HEXANE**
**Mobile phase B: ETOH/MEOH**
**A:B: 70:30**
**FLOW : 2.0ml/min**
**PDA :IK**
**Pur ref :426920**

**105604-001-057-ISOMER1 & 2 D:\2023\HPLC-05\DATA\OCT-2023\17102023 G01.lcd**

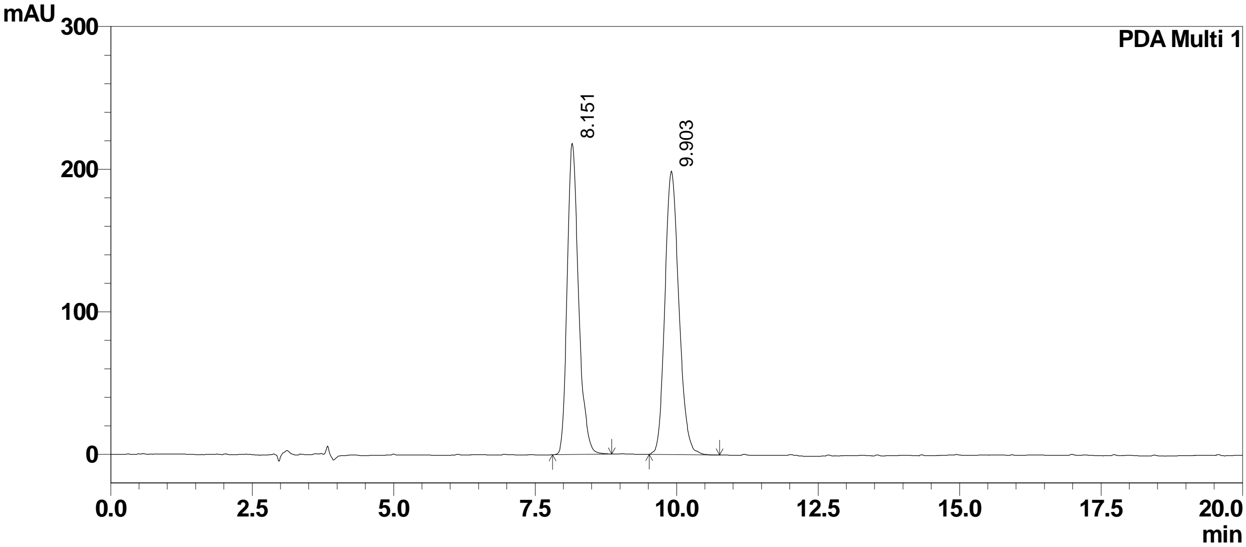

1 PDA Multi 1/281nm 4nm

**PeakTable**

**PDA Ch1 281nm 4nm**

| Peak# | Ret. Time | Area | Height | Area % |
| --- | --- | --- | --- | --- |
| 1 | 8.151 | 3058941 | 218231 | 47.257 |
| 2 | 9.903 | 3414102 | 198738 | 52.743 |
| Total | | 6473044 | 416969 | 100.000 |

Sai
make it better together

**D:\2023\HPLC-05\DATA\OCT-2023\17102023  G02.lcd**

**Acquired by : vj**
**Sample Name : 105604-001-057-ISOMER1**
**Sample ID : ATMEDU22023-439505**
**Vail # : 43**
**Injection Volume : 5 uL**
**Data File Name : 17102023  G02.lcd**
**Method File Name : Chiral-Met-B 30%_1.0 ml.lcm**
**Report File Name : Default.lcr**
**Data Acquired : 10/17/2023  11:00:04 AM**
**Description : COLUMN :  CHIRALPAK IK (250 X4.6mm,5µm)**
**Mobile phase  A: 0.1% IPAMINE in HEXANE**
**Mobile phase  B:  ETOH/MEOH**
**A:B: 70:30**
**FLOW : 2.0ml/min**
**PDA  :IK**
**Pur ref :426920**

**105604-001-057-ISOMER1 D:\2023\HPLC-05\DATA\OCT-2023\17102023  G02.lcd**

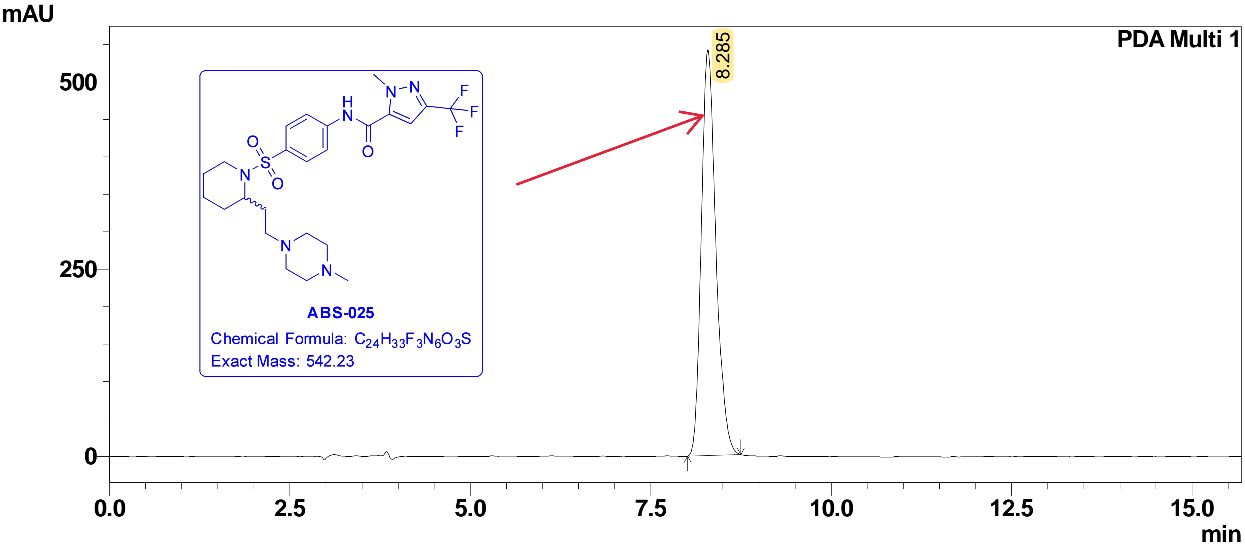

1 PDA Multi 1/280nm 4nm

**PeakTable**

**PDA Ch1 280nm 4nm**

| Peak# | Ret. Time | Area | Height | Area % |
| --- | --- | --- | --- | --- |
| 1 | 8.285 | 7644945 | 542243 | 100.000 |
| Total | | 7644945 | 542243 | 100.000 |

### D:\2023\HPLC-05\DATA\OCT-2023\17102023  G03.lcd

**Acquired by : vj**<br>
**Sample Name : 105604-001-057-ISOMER2**<br>
**Sample ID : ATMEDU22023-439517**<br>
**Vail # : 44**<br>
**Injection Volume : 5 uL**<br>
**Data File Name : 17102023  G03.lcd**<br>
**Method File Name : Chiral-Met-B 30%_1.0 ml.lcm**<br>
**Report File Name : Default.lcr**<br>
**Data Acquired : 10/17/2023  11:17:05 AM**<br>
**Description : COLUMN :  CHIRALPAK IK (250 X4.6mm,5µm)**<br>
**Mobile phase  A: 0.1% IPAMINE in HEXANE**<br>
**Mobile phase  B:  ETOH/MEOH**<br>
**A:B: 70:30**<br>
**FLOW : 2.0ml/min**<br>
**PDA  :IK**<br>
**Pur ref :426920**

**105604-001-057-ISOMER2 D:\2023\HPLC-05\DATA\OCT-2023\17102023  G03.lcd**

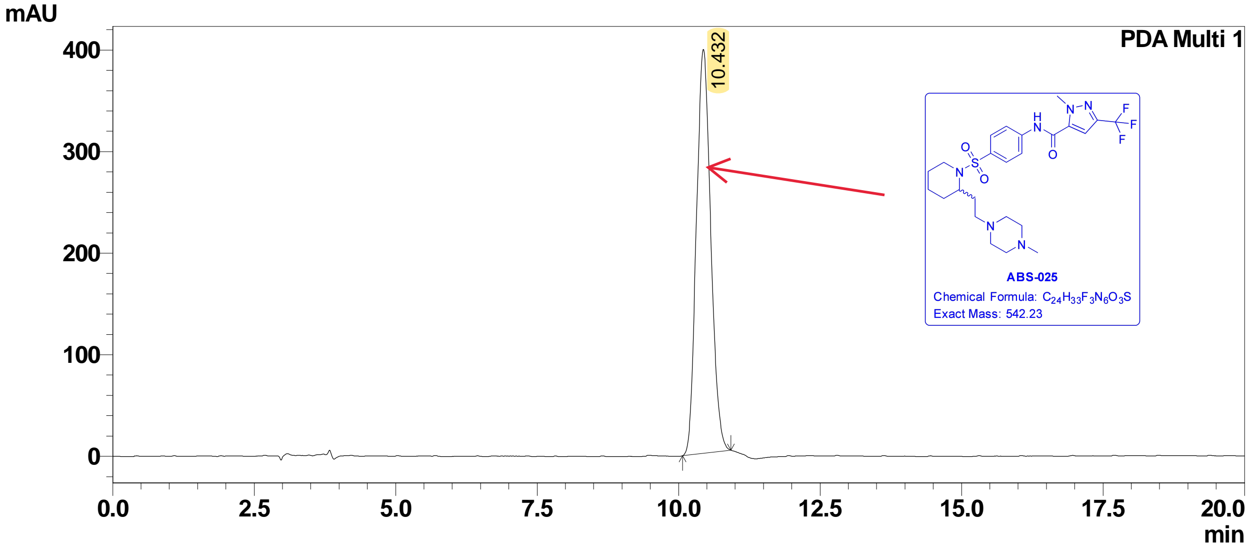

1 PDA Multi 1/280nm 4nm

#### PeakTable

**PDA Ch1 280nm 4nm**

| Peak# | Ret. Time | Area | Height | Area % |
|---|---|---|---|---|
| 1 | 10.432 | 7036375 | 397650 | 100.000 |
| Total | | 7036375 | 397650 | 100.000 |

**D:\2023\HPLC-05\DATA\OCT-2023\17102023  G01.lcd**

**Acquired by : vj**<br>
**Sample Name : 105604-001-057-ISOMER1 & 2**<br>
**Sample ID : ATMEDU22023-439505**<br>
**Vail # : 42**<br>
**Injection Volume : 5 uL**<br>
**Data File Name : 17102023  G01.lcd**<br>
**Method File Name : Chiral-Met-B 30%_1.0 ml.lcm**<br>
**Report File Name : Default.lcr**<br>
**Data Acquired : 10/17/2023  10:36:19 AM**<br>
**Description : COLUMN :  CHIRALPAK IK (250 X4.6mm,5µm)**<br>
**Mobile phase  A: 0.1% IPAMINE in HEXANE**<br>
**Mobile phase  B:  ETOH/MEOH**<br>
**A:B: 70:30**<br>
**FLOW : 2.0ml/min**<br>
**PDA  :IK**<br>
**Pur ref :426920**

**105604-001-057-ISOMER1 & 2 D:\2023\HPLC-05\DATA\OCT-2023\17102023  G01.lcd**

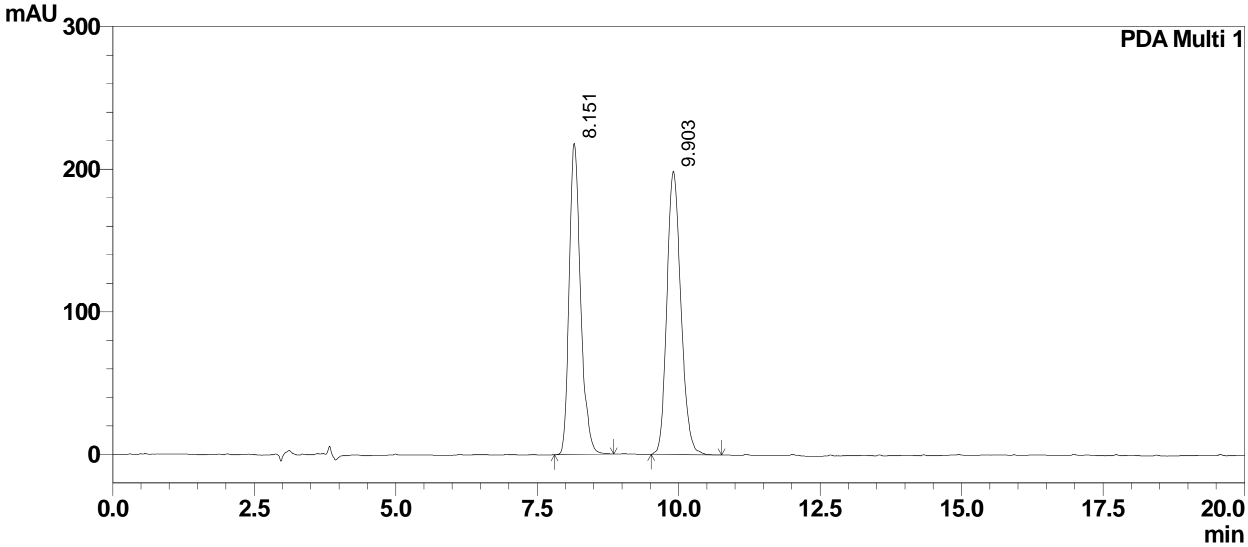

1 PDA Multi 1/281nm 4nm

#### PeakTable

**PDA Ch1 281nm 4nm**

| Peak# | Ret. Time | Area | Height | Area % |
| --- | --- | --- | --- | --- |
| 1 | 8.151 | 3058941 | 218231 | 47.257 |
| 2 | 9.903 | 3414102 | 198738 | 52.743 |
| Total | | 6473044 | 416969 | 100.000 |

CCC-853-108710-001-018-ISOMER_1 #538 RT: 2.87 AV: 1 SM: 11G NL: 6.80E8
T: FTMS + p ESI Full ms [400.0000-700.0000]

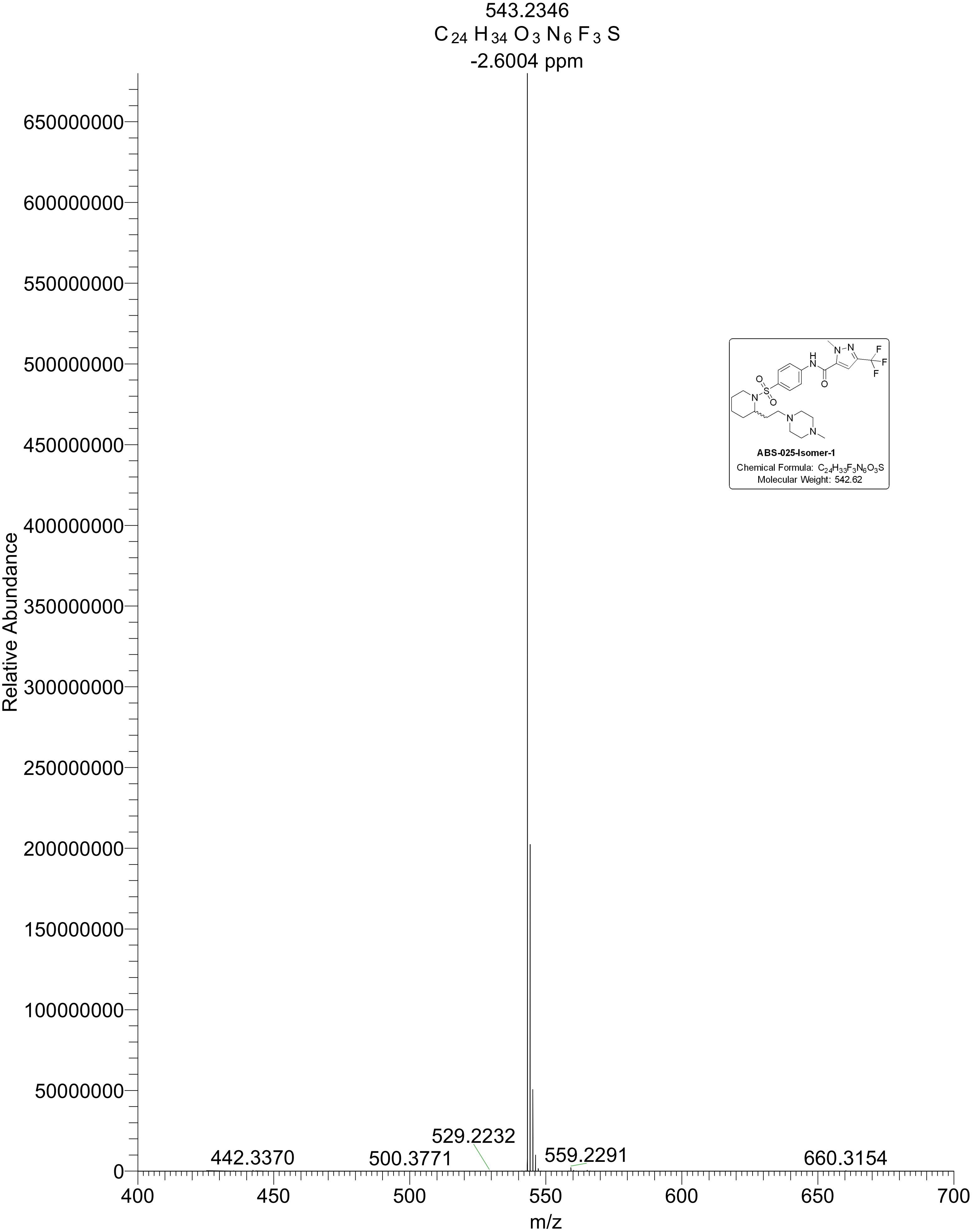

**ABS-025-Isomer-1**
Chemical Formula: $C_{24}H_{33}F_3N_6O_3S$
Molecular Weight: 542.62

CCC-853-108710-001-018-ISOMER_1 #538 RT: 2.87 AV: 1 SM: 11G NL: 6.80E8
T: FTMS + p ESI Full ms [400.0000-700.0000]

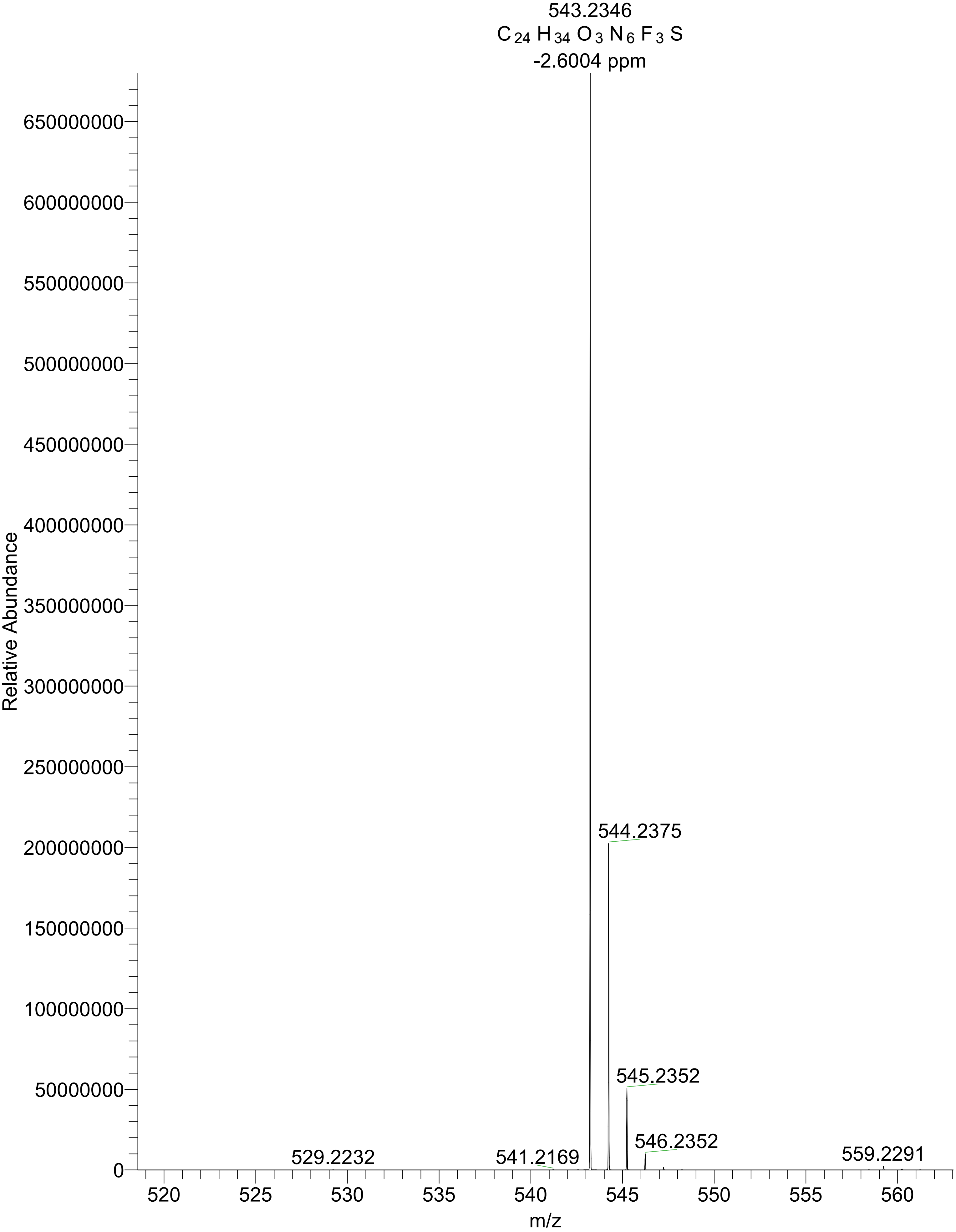

CCC-853-108710-001-019-ISOMER-2{ATMEDU22025-751392} IN DMSO-d6
FILE NO. 181125BM040
BRUKER 400 MHz
AMC-NMR-008

Sai Make it better together

Current Data Parameters

| | |
|---|---|
| NAME | 181125BM040- 751392 |
| EXPNO | 206 |
| PROCNO | 1 |

F2 - Acquisition Parameters

| | | |
|---|---|---|
| Date_ | 20251118 | |
| Time | 12.52 | h |
| INSTRUM | Avance Neo | |
| PROBHD | Z163739_1157 | |
| PULPROG | zg30 | |
| TD | 32668 | |
| SOLVENT | DMSO | |
| NS | 48 | |
| DS | 0 | |
| SWH | 8196.721 | Hz |
| FIDRES | 0.501820 | Hz |
| AQ | 1.9927480 | sec |
| RG | 101 | |
| DW | 61.000 | usec |
| DE | 13.89 | usec |
| TE | 298.3 | K |
| D1 | 2.00000000 | sec |
| TD0 | 1 | |
| SFO1 | 400.2324714 | MHz |
| NUC1 | 1H | |
| P0 | 2.67 | usec |
| P1 | 8.00 | usec |
| PLW1 | 21.11700000 | W |

F2 - Processing parameters

| | | |
|---|---|---|
| SI | 65536 | |
| SF | 400.2300020 | MHz |
| WDW | EM | |
| SSB | 0 | |
| LB | 0.30 | Hz |
| GB | 0 | |
| PC | 1.00 | |

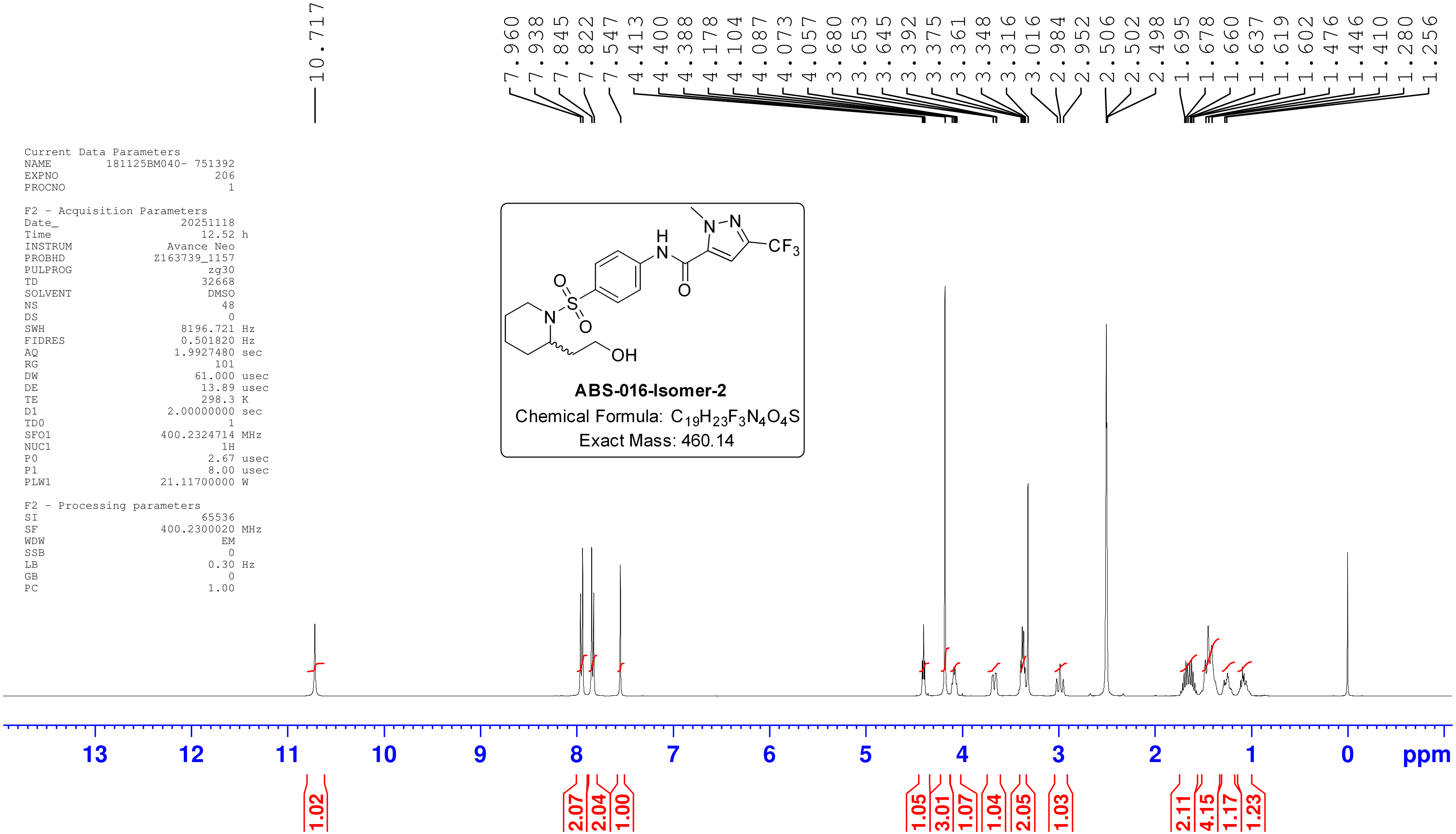

CCC-853-108710-001-019-ISOMER-2{ATMEDU22025-751894} IN DMSO-d6
C13 Expt
FILE NO 181125BM056-751984
BRUKER 400MHz
AMC-NMR-009

Sai Make it better together

Current Data Parameters

| | |
|---|---|
| NAME | 181125BM056-751984 |
| EXPNO | 10 |
| PROCNO | 1 |

F2 - Acquisition Parameters

| | |
|---|---|
| Date_ | 20251118 |
| Time | 16.54 |
| INSTRUM | Avance |
| PROBHD | Z163739_1187 |
| PULPROG | zgpg30 |
| TD | 65536 |
| SOLVENT | DMSO |
| NS | 1024 |
| DS | 4 |
| SWH | 23809.524 |
| FIDRES | 0.726609 |
| AQ | 1.3762560 |
| RG | 101 |
| DW | 0.000 |
| DE | 6.50 |
| TE | 298.2 |
| D1 | 2.00000000 |
| D11 | 0.03000000 |
| TD0 | 1 |
| SFO1 | 100.6731249 |
| NUC1 | 13C |
| P0 | 2.67 |
| P1 | 8.00 |
| PLW1 | 104.70000000 |
| SFO2 | 400.3316013 |
| NUC2 | 1H |
| CPDPRG2 | waltz65 |
| PCPD2 | 90.00 |
| PLW2 | 24.17200000 |
| PLW12 | 0.19099000 |
| PLW13 | 0.09606600 |

F2 - Processing parameters

| | |
|---|---|
| SI | 32768 |
| SF | 100.6631084 MHz |
| WDW | EM |
| SSB | 0 |
| LB | 1.00 Hz |
| GB | 0 |
| PC | 1.40 |

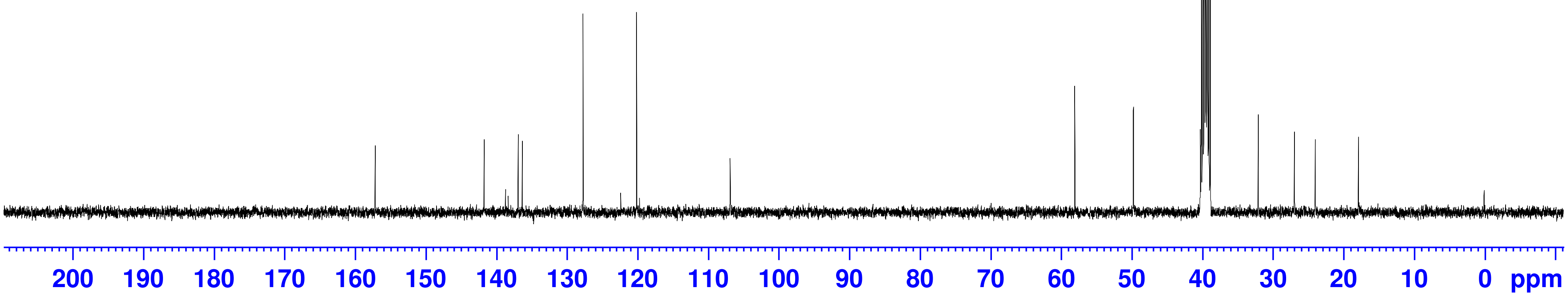

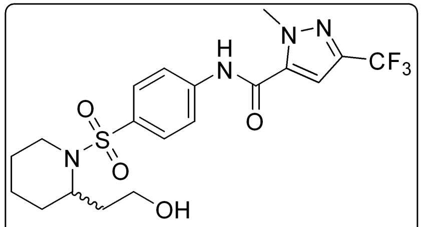

**ABS-016-Isomer-2**
Chemical Formula: $C_{19}H_{23}F_3N_4O_4S$
Exact Mass: 460.14

18112025_050-2A

4: Diode Array
Range: 1.17e+2

| Time | Height | Area | Area% |
| --- | --- | --- | --- |
| 1.68 | 386119 | 6021.11 | 0.34 |
| 1.82 | 116881184 | 1736390.88 | 99.39 |
| 1.97 | 343166 | 4669.28 | 0.27 |

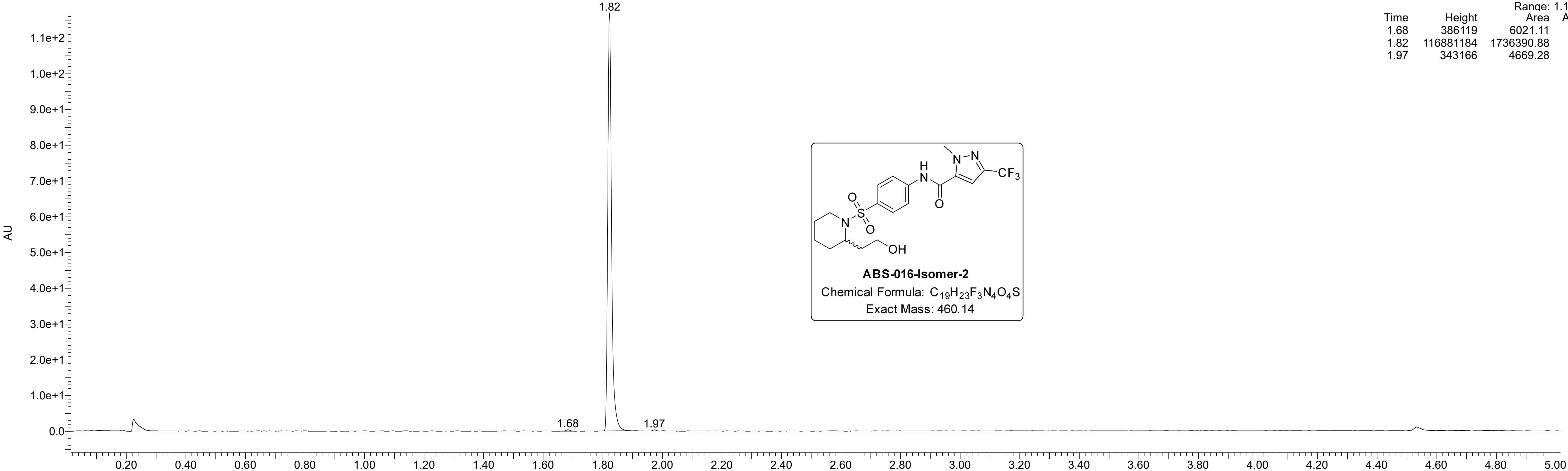

**ABS-016-Isomer-2**
Chemical Formula: $C_{19}H_{23}F_3N_4O_4S$
Exact Mass: 460.14

18112025_050-2A

2: Scan ES+
TIC
2.04e8

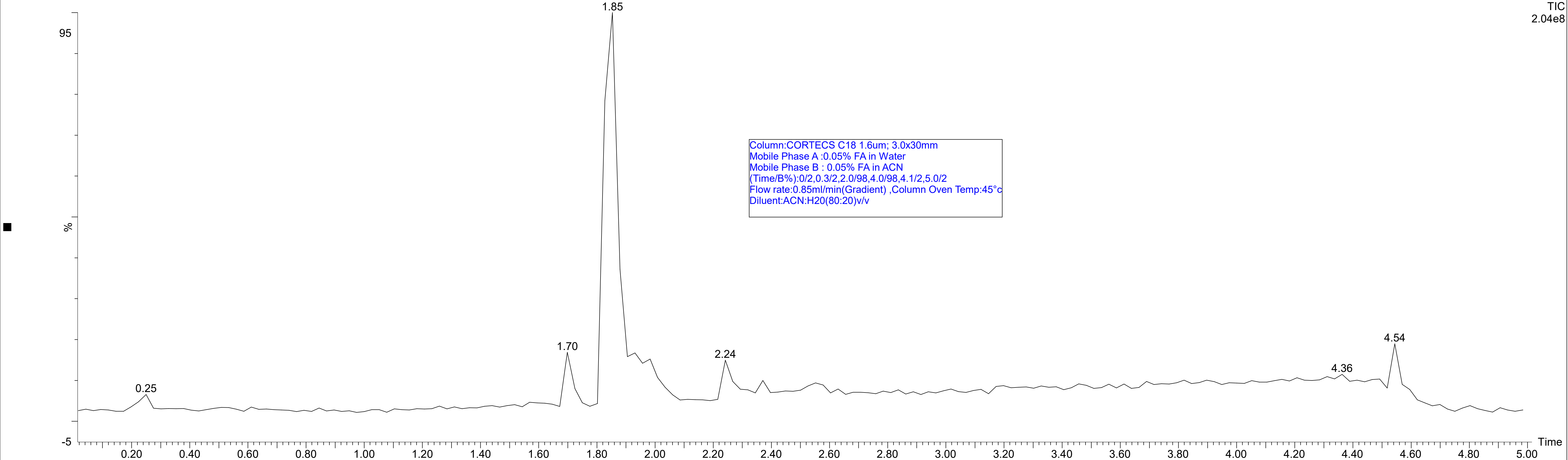

Column:CORTECS C18 1.6um; 3.0x30mm
Mobile Phase A :0.05% FA in Water
Mobile Phase B : 0.05% FA in ACN
(Time/B%):0/2,0.3/2,2.0/98,4.0/98,4.1/2,5.0/2
Flow rate:0.85ml/min(Gradient) ,Column Oven Temp:45°c
Diluent:ACN:H20(80:20)v/v

18112025_050-2A 71 (1.828)

2: Scan ES+
8.32e7

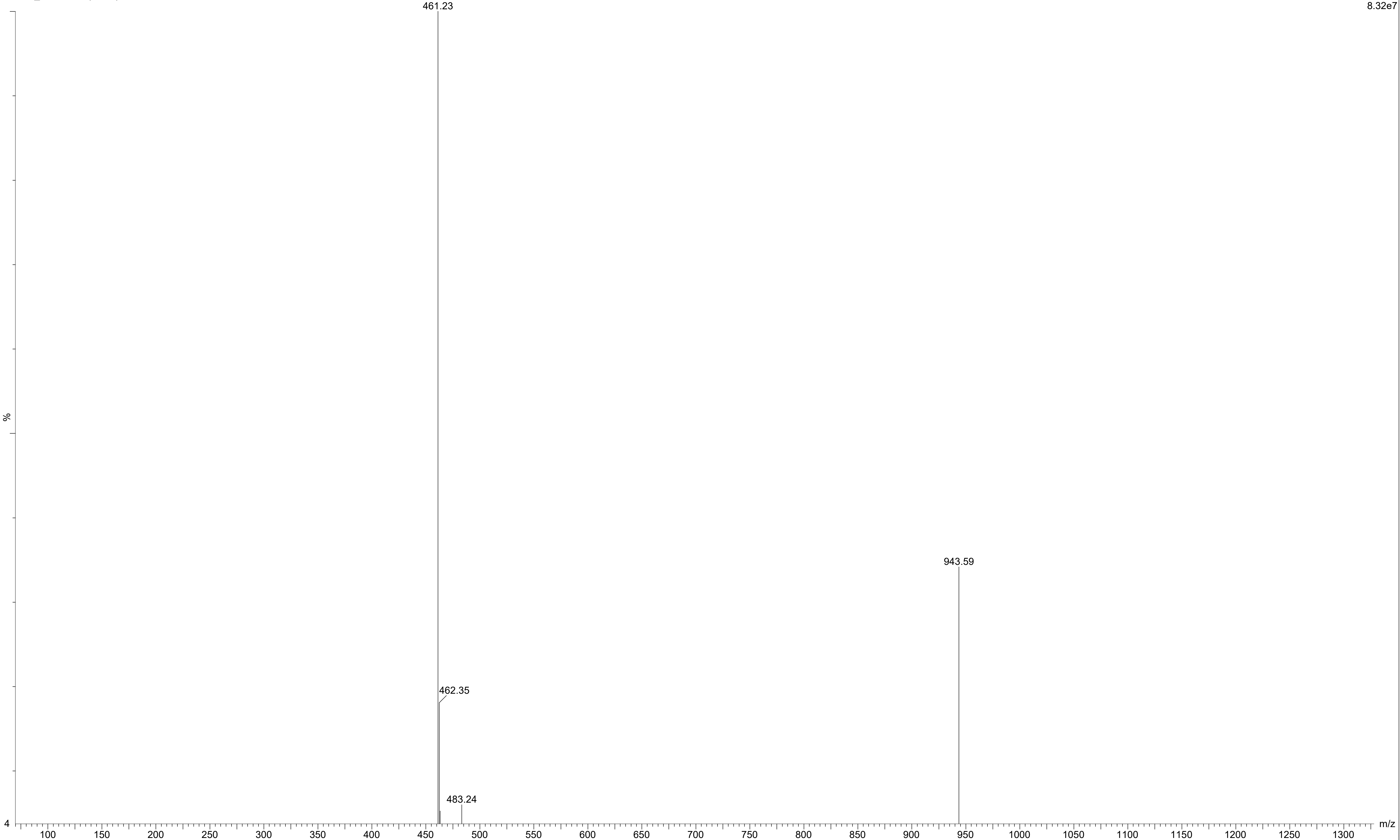

**SAMPLE ID:CCC-853-108710-001-019-ISOMER-2**
**TRF NO:ATMEDU22025-751391**
**Vial No:1:F,7**

**Sai Life Sciences Limited**
**LCMS REPORT**

**Date of Analysis:18-Nov-2025;14:14:27**
**Instrument ID:AMC-LCMS-15**

18112025_050-2A 71 (1.828)

2: Scan ES+
8.32e7

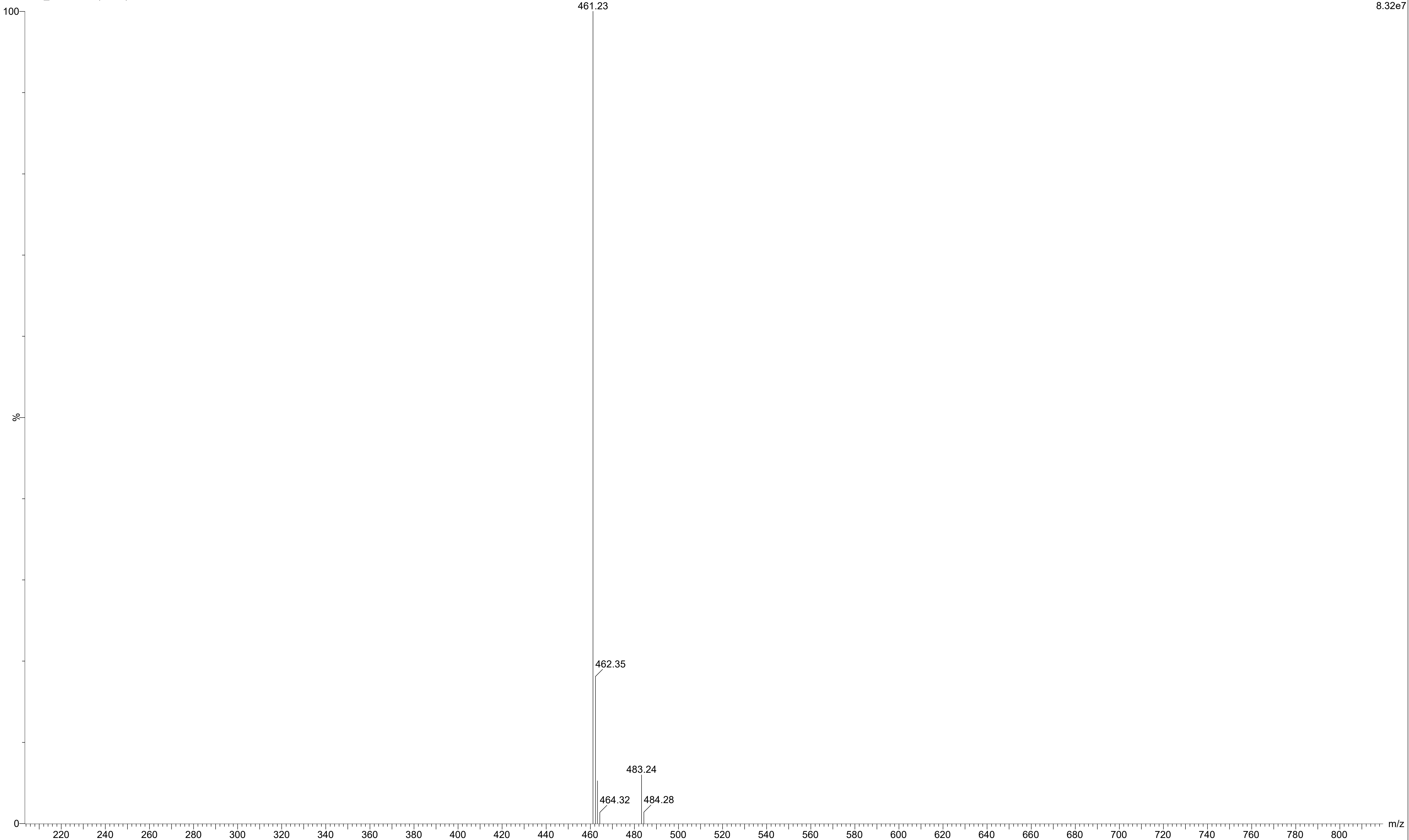

### SAI LIFESCIENCE LTD
### HPLC REPORT

Sai
make it better together

| | | | |
|---|---|---|---|
| Sample Name: | CCC-853-108710-001-019-ISOMER-2 | | |
| Sample Type | ATR | Acquired By: | MCAnalyst |
| Vial: | 1:C,3 | Sample Set Name: | 18_NOV_2025 |
| Injection #: | 1 | Acq. Method Set: | YMC_12M_FA_MTH_PDA |
| Injection Volume: | 0.10 ul | Processing Method: | 001_SPLT |
| Run Time: | 12.0 Minutes | Channel Name: | PDA Max Plot 210.0 - 400.0 |
| TRF No: | ATMEDU22025-751389 | Proc. Chnl. Descr.: | PDA Spectrum PDA MaxPlot (190.0 [illegible] |
| Date Acquired: | 18-11-2025 12:57:03 IST | | |
| Date Processed: | 18-11-2025 12:45:38 IST | | |

Column: YMC Triart C-18 1.9um,100 mm X2.1 mm
Mobile Phase A: 0.05% FA in Water
Mobile Phase B: 0.05% FA in Acetonitrile
Colum Temperature: 50°C
Flow Rate:0.5mL/min
Gradient: 0/2,2/2,6/90,9/90,9.1/2,12/2
Diluent:ACN:Water(80:20)V/V
Instrument ID:AMC-UPLC-06

#### Auto-Scaled Chromatogram

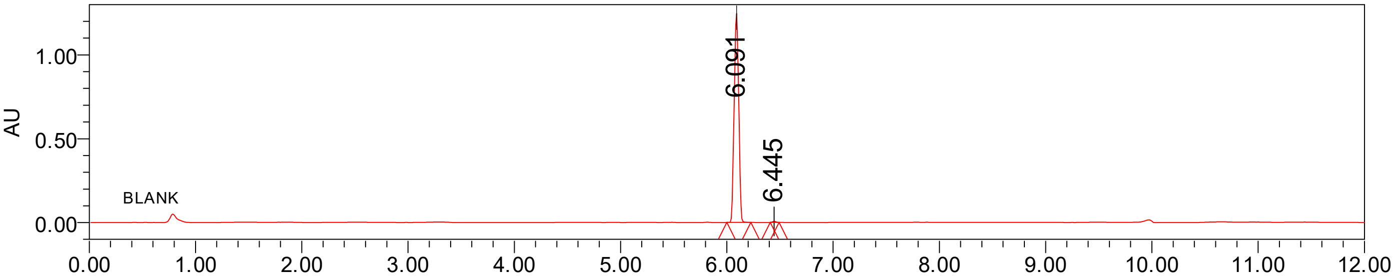

Peak Results

| | Name | RT | Area (µV*sec) | % Area |
|---|---|---|---|---|
| 1 | | 6.091 | 3709819 | 99.61 |
| 2 | | 6.445 | 14369 | 0.39 |

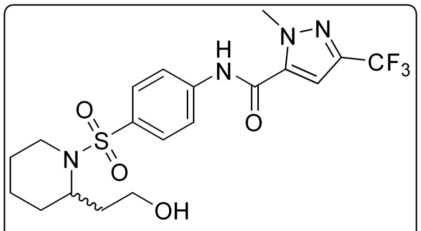

**ABS-016-Isomer-2**
Chemical Formula: $C_{19}H_{23}F_3N_4O_4S$
Exact Mass: 460.14

### SAMPLE INFORMATION

| | | | |
|---|---|---|---|
| Sample Name : | CCC-853-108710-001-019-ISOMER-2 | Acquired By: | MCAnalyst |
| | | Sample Set Name: | 18112025_c |
| Vial: | 61 | Acq. Method Set: | chiral_ B_ P1_1ml_MS |
| Injection #: | 1 | Processing Method: | PROCESS 004 |
| Injection Volume: | 8.00 ul | Channel Name: | 280.0nm@1 |
| Run Time: | 20.0 Minutes | Proc. Chnl. Descr.: | 2998 PDA 280.0 nm (2998 |
| Date Acquired: | 18-11-2025 13:18:39 IST | | 18-11-2025 14:31:46 IST |
| Date Processed: | | | |

| | | | |
|---|---|---|---|
| Sample Name : | CCC-853-108710-001-019-ISOMER-2 | MobilePhase A : | 0.1%IPAMINE in HEXANE |
| Tracker ID : | ATMEDU22025-751390 | Mobile Phase B- | ACN |
| Column Name : | CHIRALPAK IG (250*4.6mm,5µ) | | |
| Column ID : | M-ARD-CAL-025 | A B : | 70:30 |
| Flow rate : | 1.0ml/min | System Name : | AMC_HPLC_29 |
| Comment- | REF:420470 | Analyst Name: | BHUSHAN |

#### Auto-Scaled Chromatogram

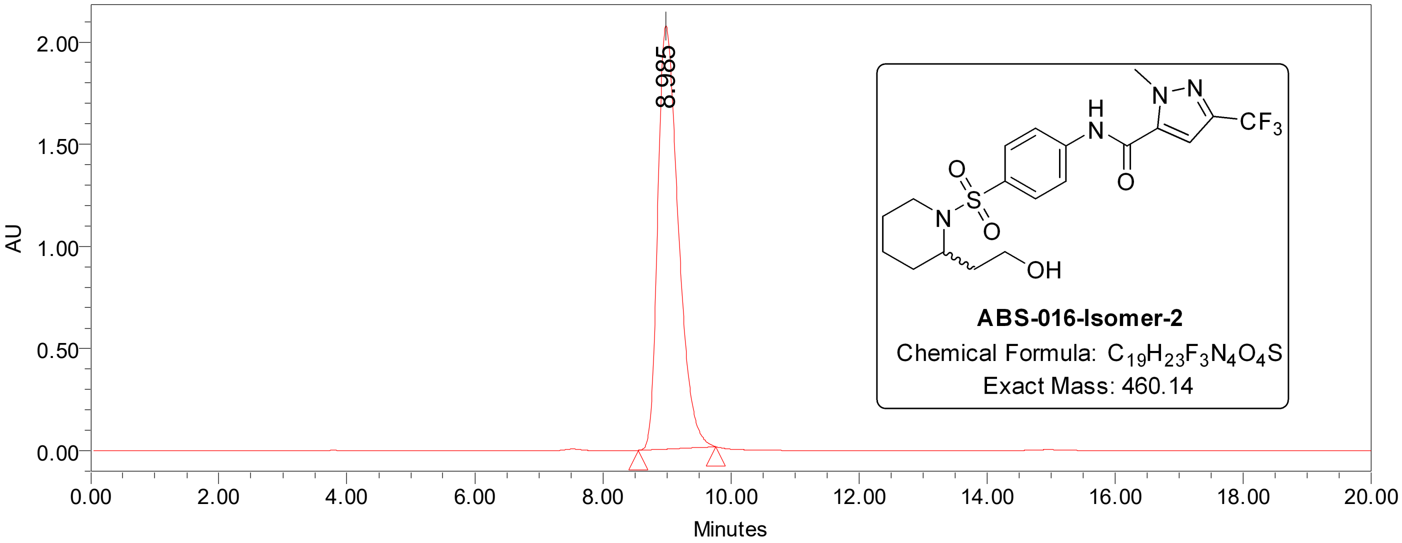

PDA Result Table

| | Name | RT | Area (µV*sec) | % Area | Height (µV) | Width (sec) | Resolution | USP Tailing |
|---|---|---|---|---|---|---|---|---|
| 1 | | 8.985 | 46136446 | 100.00 | 2072235 | 72.999 | | |

### Spectrum Index Plot

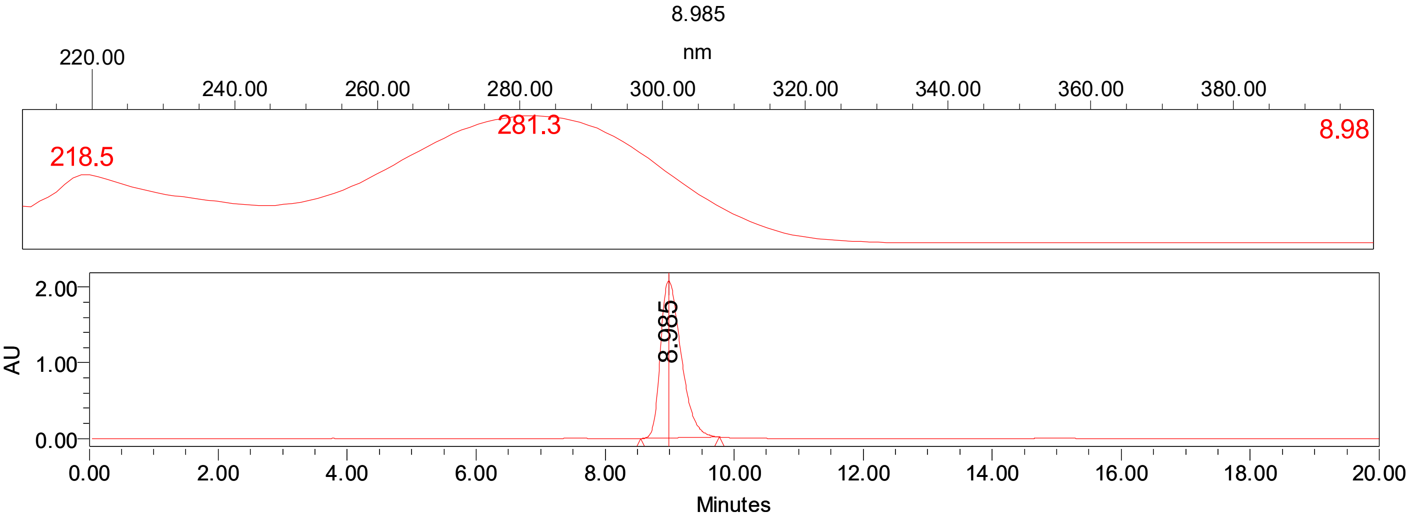

### SAMPLE INFORMATION

| | | | |
|---|---|---|---|
| Sample Name : | CCC-853-108710-001-019-ISOMER-CO | Acquired By: | MCAnalyst |
| | | Sample Set Name: | 18112025_c |
| Vial: | 60 | Acq. Method Set: | chiral_ B_ P1_1ml_MS |
| Injection #: | 1 | Processing Method: | PROCESS 04 |
| Injection Volume: | 8.00 ul | Channel Name: | 280.0nm |
| Run Time: | 20.0 Minutes | Proc. Chnl. Descr.: | 2998 PDA 280.0 nm (2998 |
| | | | 18-11-2025 14:44:55 IST |
| Date Acquired: | 18-11-2025 12:57:54 IST | | |
| Date Processed: | | | |

| | | | |
|---|---|---|---|
| Sample Name : | CCC-853-108710-001-019-ISOMER-CO | MobilePhase A : | 0.1%IPAMINE in HEXANE |
| Tracker ID : | ATMEDU22025-751390+751378 | Mobile Phase B- | ACN |
| Column Name : | CHIRALPAK IG (250*4.6mm,5µ) | | |
| Column ID : | M-ARD-CAL-025 | A B : | 70:30 |
| Flow rate : | 1.0ml/min | System Name : | AMC_HPLC_29 |
| Comment- | REF:420470 | Analyst Name: | BHUSHAN |

#### Auto-Scaled Chromatogram

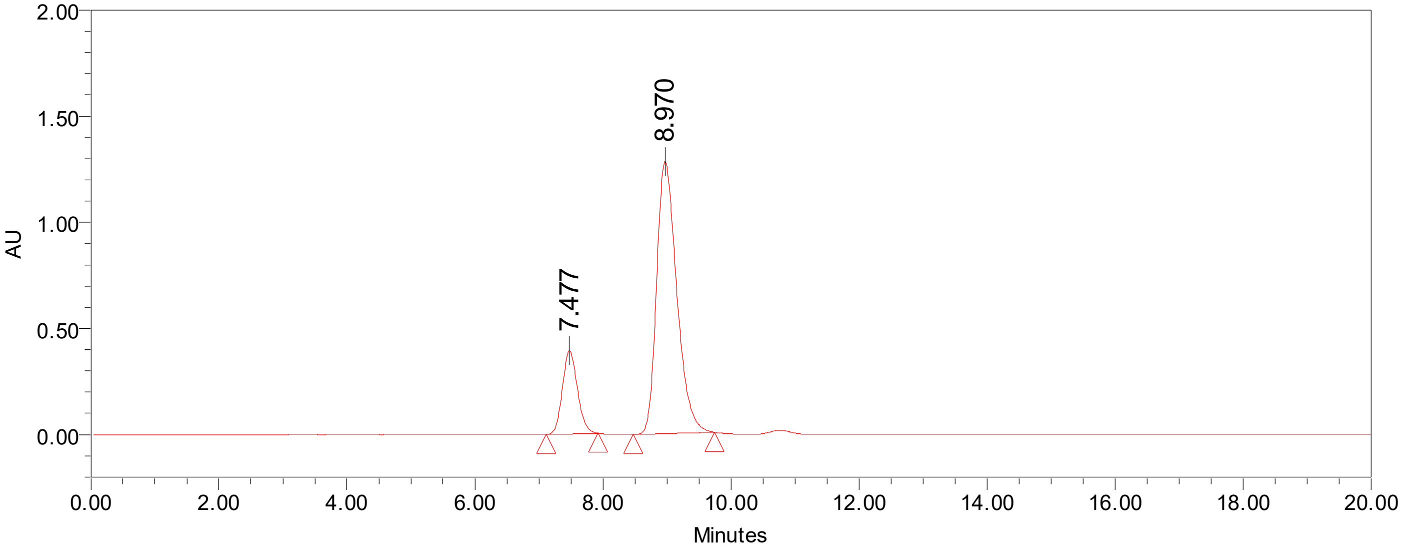

PDA Result Table

| | Name | RT | Area (µV*sec) | % Area | Height (µV) | Width (sec) | Resolution | USP Tailing |
|---|---|---|---|---|---|---|---|---|
| 1 | | 7.477 | 6370521 | 18.53 | 391810 | 48.999 | | |
| 2 | | 8.970 | 28007177 | 81.47 | 1281636 | 75.999 | | |

### Spectrum Index Plot

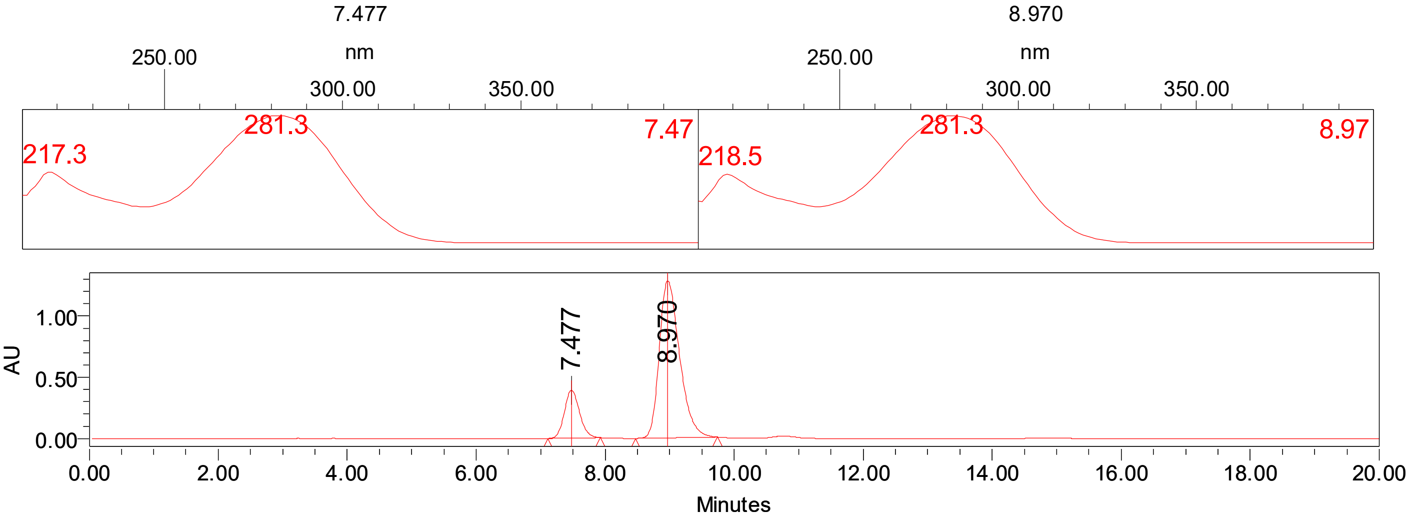

CCC-853-108710-001-019_ISOMER_2 #610 RT: 3.19 AV: 1 SM: 11G NL: 6.68E7
T: FTMS + p ESI Full ms [400.0000-700.0000]

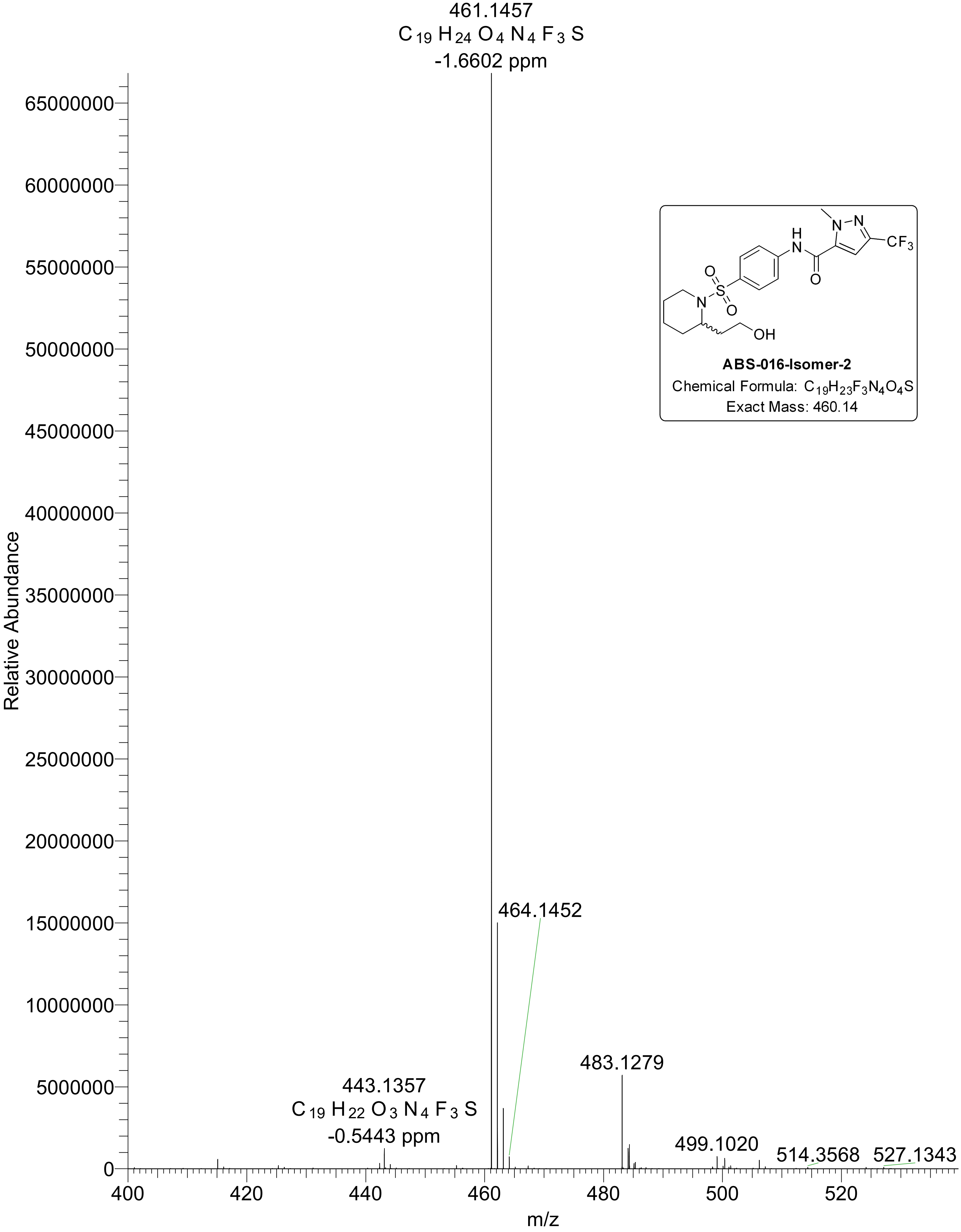

CCC-853-108710-001-019_ISOMER_2 #610 RT: 3.19 AV: 1 SM: 11G NL: 6.68E7
T: FTMS + p ESI Full ms [400.0000-700.0000]

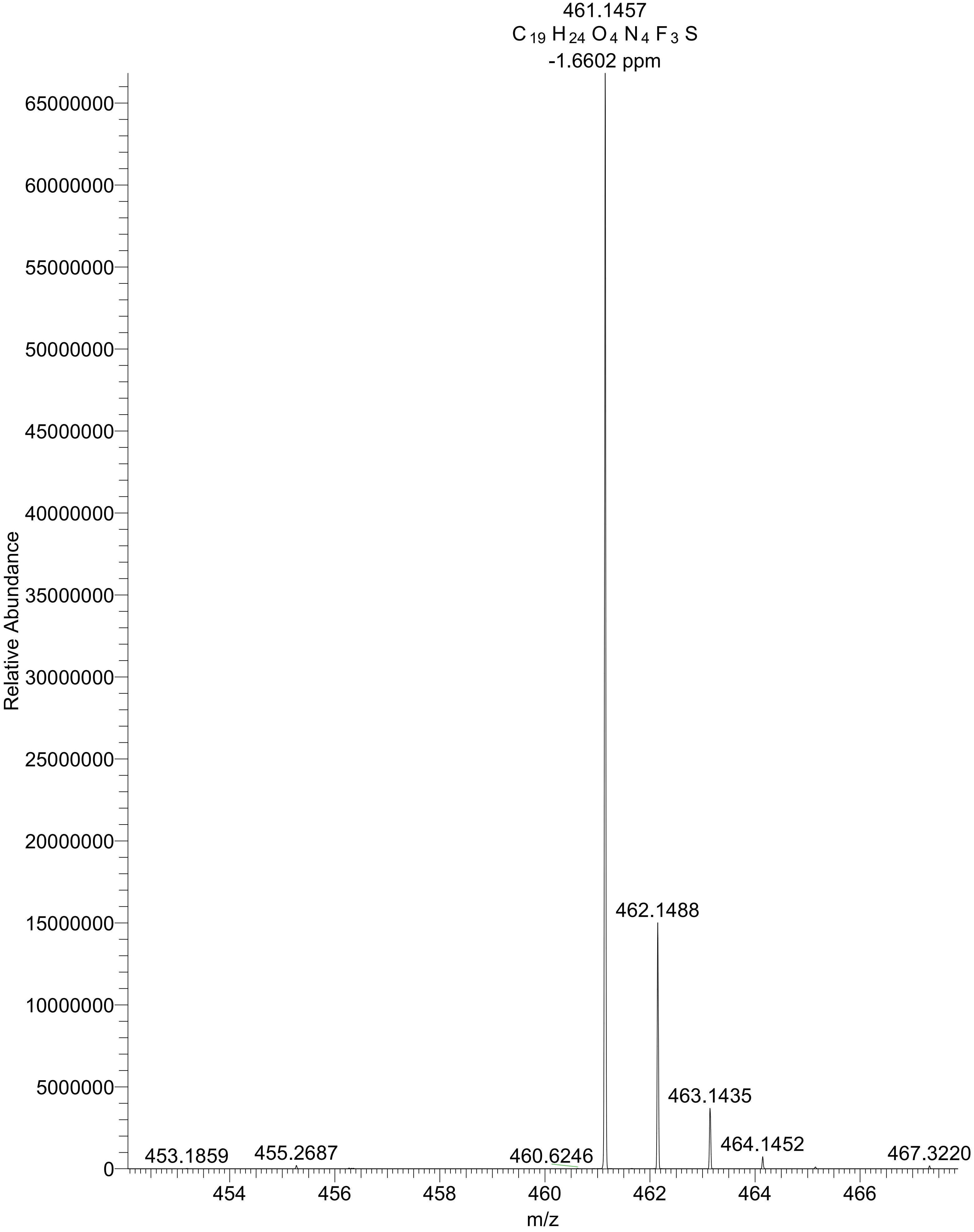

CCC-853-108710-001-019-ISOMER-1{ATMEDU22025-751380}    IN DMSO-d6
FILE NO. 181125BM039
BRUKER 400 MHz
AMC-NMR-008

Sai
Make it better together

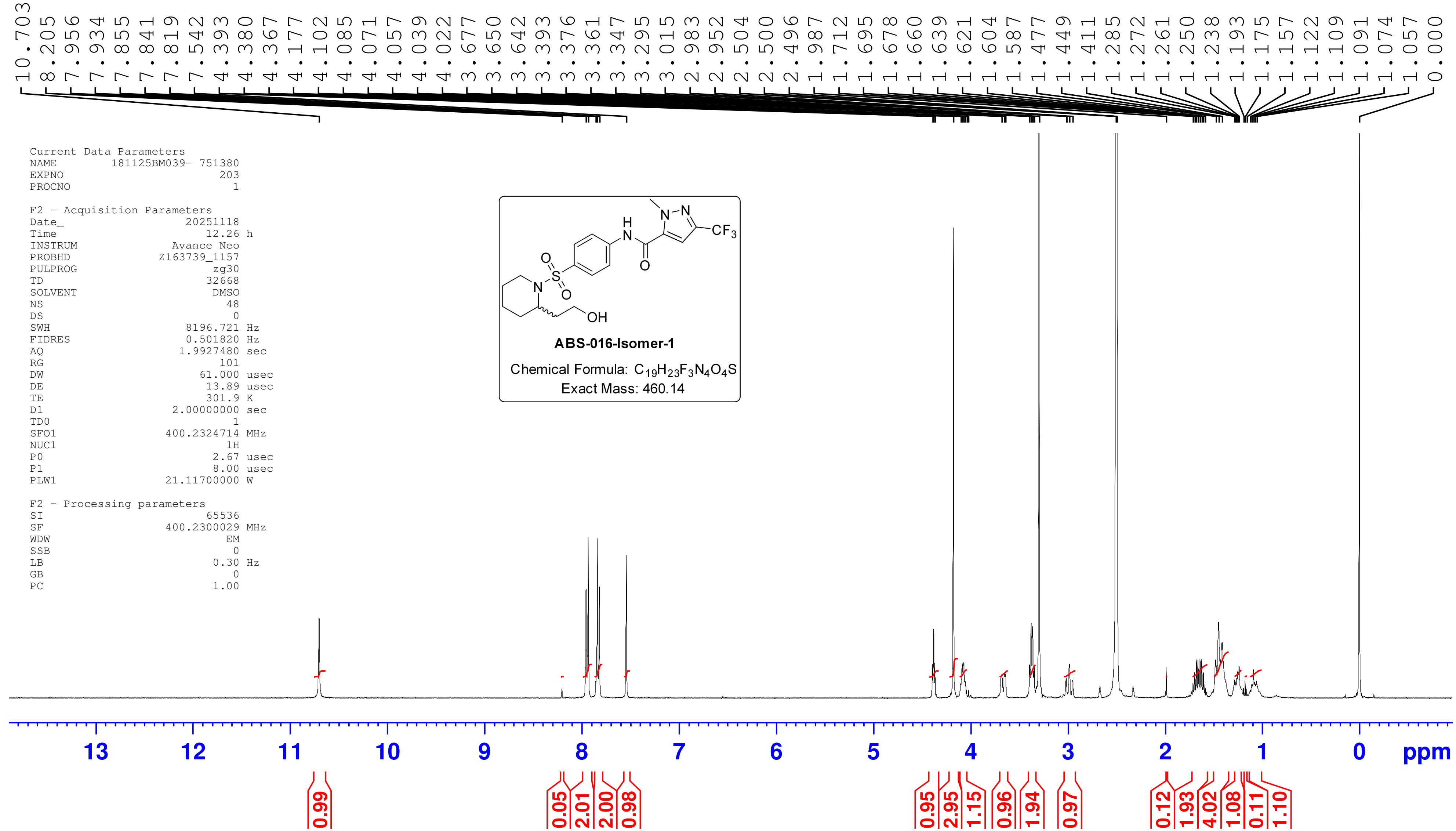

Current Data Parameters

| | |
|---|---|
| NAME | 181125BM039- 751380 |
| EXPNO | 203 |
| PROCNO | 1 |

F2 - Acquisition Parameters

| | | |
|---|---|---|
| Date_ | 20251118 | |
| Time | 12.26 | h |
| INSTRUM | Avance Neo | |
| PROBHD | Z163739_1157 | |
| PULPROG | zg30 | |
| TD | 32668 | |
| SOLVENT | DMSO | |
| NS | 48 | |
| DS | 0 | |
| SWH | 8196.721 | Hz |
| FIDRES | 0.501820 | Hz |
| AQ | 1.9927480 | sec |
| RG | 101 | |
| DW | 61.000 | usec |
| DE | 13.89 | usec |
| TE | 301.9 | K |
| D1 | 2.00000000 | sec |
| TD0 | 1 | |
| SFO1 | 400.2324714 | MHz |
| NUC1 | 1H | |
| P0 | 2.67 | usec |
| P1 | 8.00 | usec |
| PLW1 | 21.11700000 | W |

F2 - Processing parameters

| | | |
|---|---|---|
| SI | 65536 | |
| SF | 400.2300029 | MHz |
| WDW | EM | |
| SSB | 0 | |
| LB | 0.30 | Hz |
| GB | 0 | |
| PC | 1.00 | |

**ABS-016-Isomer-1**

Chemical Formula: $C_{19}H_{23}F_3N_4O_4S$
Exact Mass: 460.14

CCC-853-108710-001-019-ISOMER-1{ATMEDU22025-774022}
13C  IN DMSO-d6
FILE NO: 201125BM133
BRUKER 400MHZ
AMC-NMR-07

Sai Make it better together

Current Data Parameters

| | |
|---|---|
| NAME | 201125BM133-761519 |
| EXPNO | 150 |
| PROCNO | 1 |

F2 - Acquisition Parameters

| | | |
|---|---|---|
| Date_ | 20251121 | |
| Time | 6.42 | h |
| INSTRUM | Avance | |
| PROBHD | Z167430_0066 | |
| PULPROG | zgpg30 | |
| TD | 65536 | |
| SOLVENT | DMSO | |
| NS | 1500 | |
| DS | 4 | |
| SWH | 23809.524 | Hz |
| FIDRES | 0.726609 | Hz |
| AQ | 1.3762560 | sec |
| RG | 5 | |
| DW | 21.000 | usec |
| DE | 18.00 | usec |
| TE | 298.2 | K |
| D1 | 2.00000000 | sec |
| D11 | 0.03000000 | sec |
| TD0 | 1 | |
| SFO1 | 100.6907281 | MHz |
| NUC1 | 13C | |
| P0 | 3.33 | usec |
| P1 | 10.00 | usec |
| PLW1 | 48.06700000 | W |
| SFO2 | 400.4016016 | MHz |
| NUC2 | 1H | |
| CPDPRG2 | waltz65 | |
| PCPD2 | 80.00 | usec |
| PLW2 | 8.89120000 | W |
| PLW12 | 0.19814955 | W |
| PLW13 | 0.09931255 | W |

F2 - Processing parameters

| | | |
|---|---|---|
| SI | 32768 | |
| SF | 100.6807100 | MHz |
| WDW | EM | |
| SSB | 0 | |
| LB | 1.00 | Hz |
| GB | 0 | |
| PC | 1.40 | |

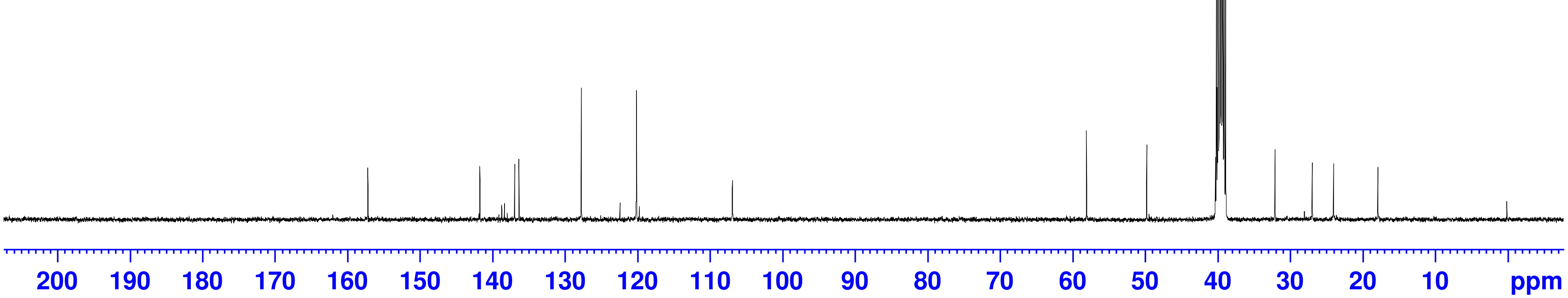

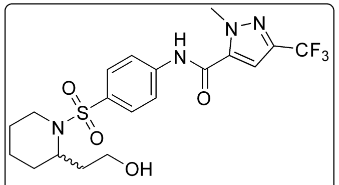

**ABS-016-Isomer-1**

Chemical Formula: $C_{19}H_{23}F_3N_4O_4S$
Exact Mass: 460.14

**SAMPLE ID:CCC-853-108710-001-019-ISOMER-1**
**TRF NO:ATMEDU22025-751379**
**Vial No:1:F,4**

**Sai Life Sciences Limited**
**LCMS REPORT**

**Date of Analysis:18-Nov-2025;13:07:42**
**Instrument ID:AMC-LCMS-15**

18112025_047A

4: Diode Array
Range: 1.064e+2

| Time | Height | Area | Area% |
| --- | --- | --- | --- |
| 1.83 | 106214624 | 1793134.38 | 93.03 |
| 1.98 | 7784465 | 125314.67 | 6.50 |
| 2.02 | 419134 | 9060.53 | 0.47 |

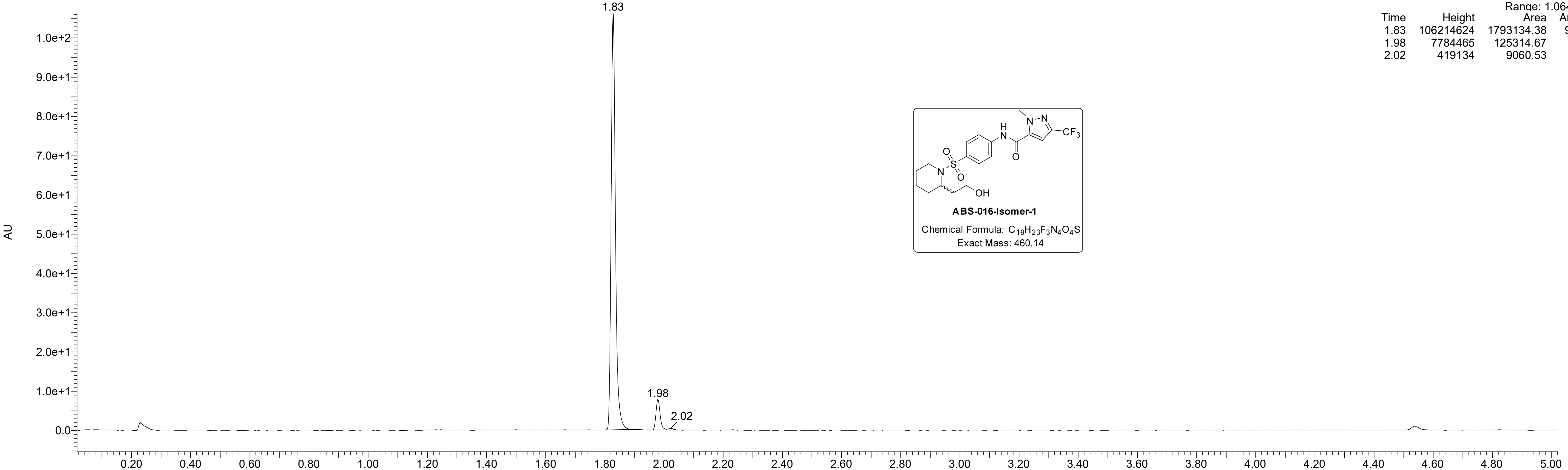

**ABS-016-Isomer-1**

Chemical Formula: $C_{19}H_{23}F_3N_4O_4S$
Exact Mass: 460.14

18112025_047A

2: Scan ES+
TIC
2.13e8

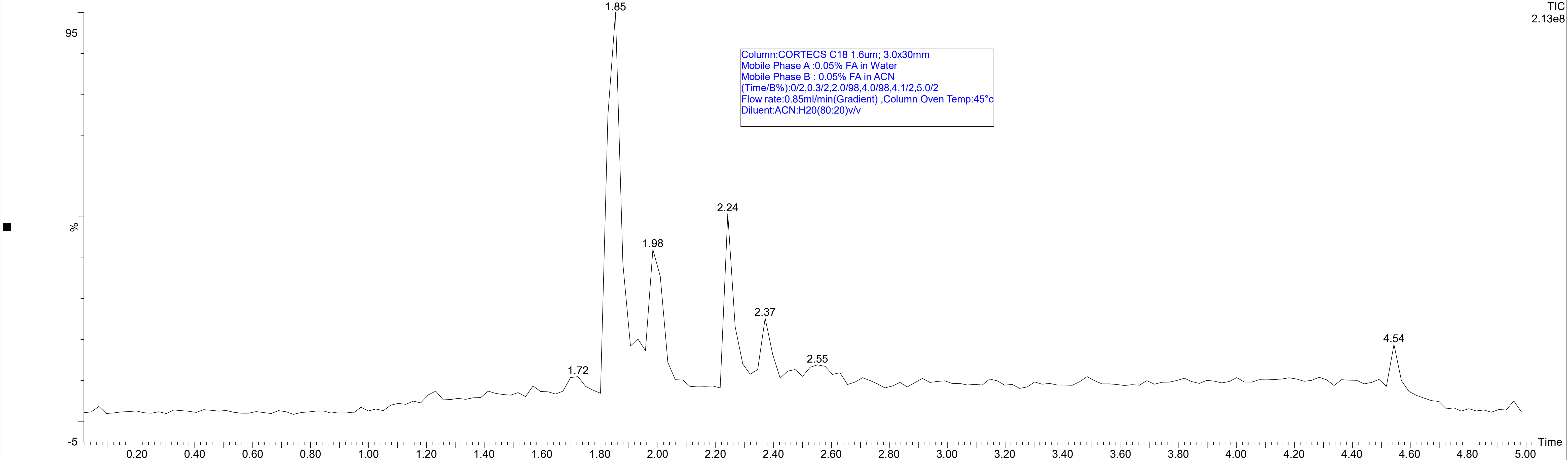

Column:CORTECS C18 1.6um; 3.0x30mm
Mobile Phase A :0.05% FA in Water
Mobile Phase B : 0.05% FA in ACN
(Time/B%):0/2,0.3/2,2.0/98,4.0/98,4.1/2,5.0/2
Flow rate:0.85ml/min(Gradient) ,Column Oven Temp:45°c
Diluent:ACN:H20(80:20)v/v

18112025_047A 72 (1.853)

2: Scan ES+
1.14e8

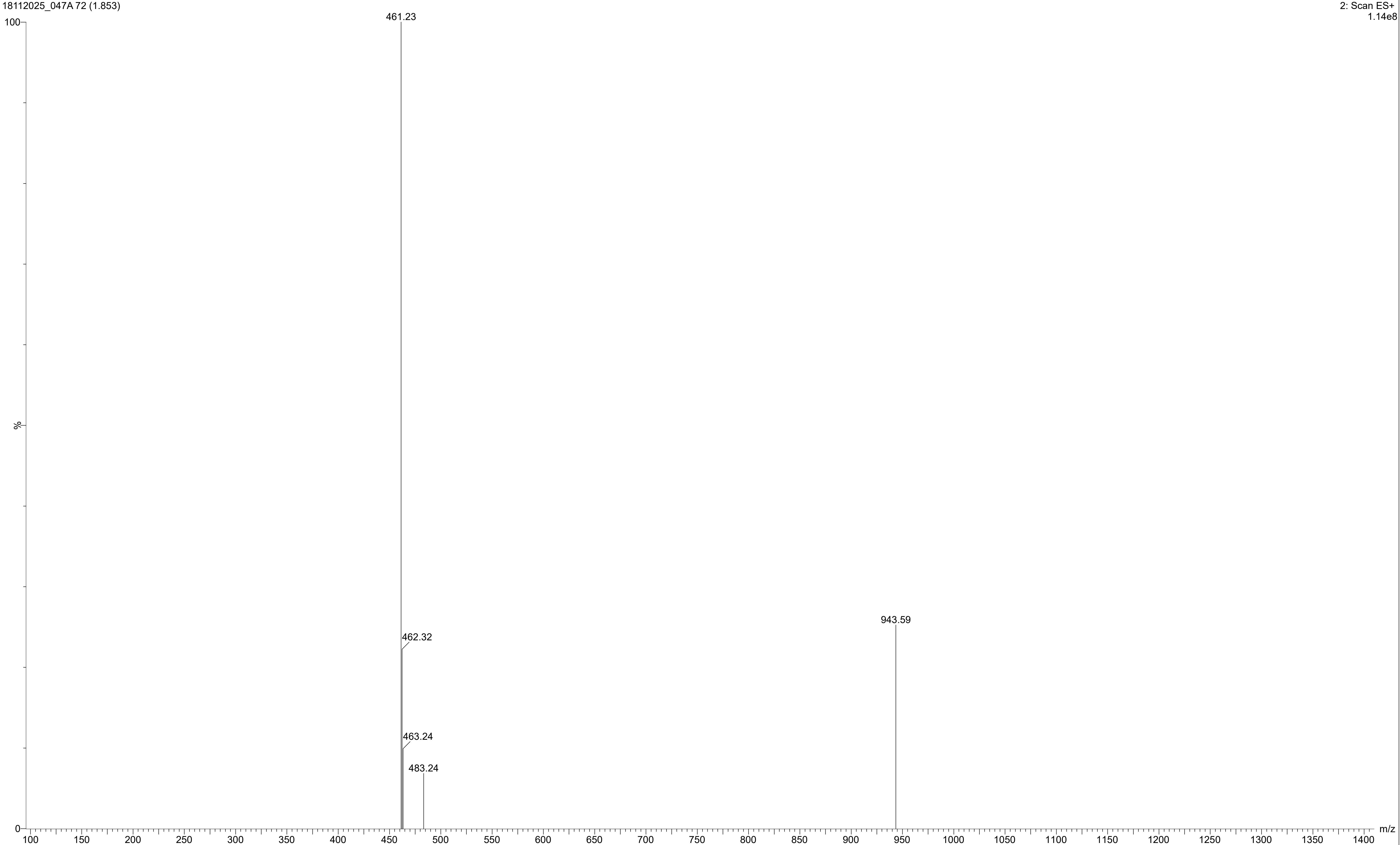

18112025_047A 72 (1.853)

2: Scan ES+
1.14e8

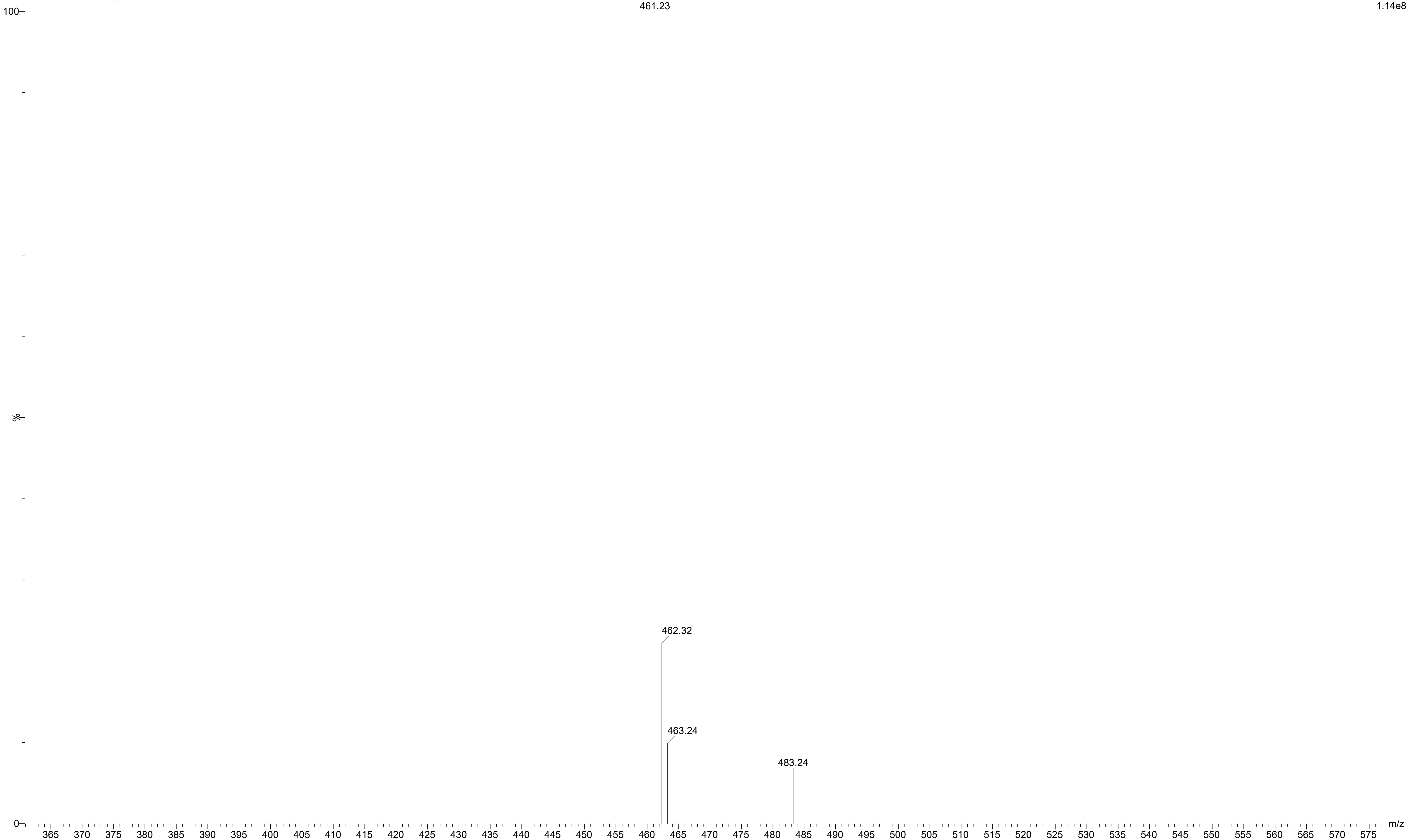

18112025_047A 77 (1.983) Cm (77-72)

2: Scan ES+
1.82e7

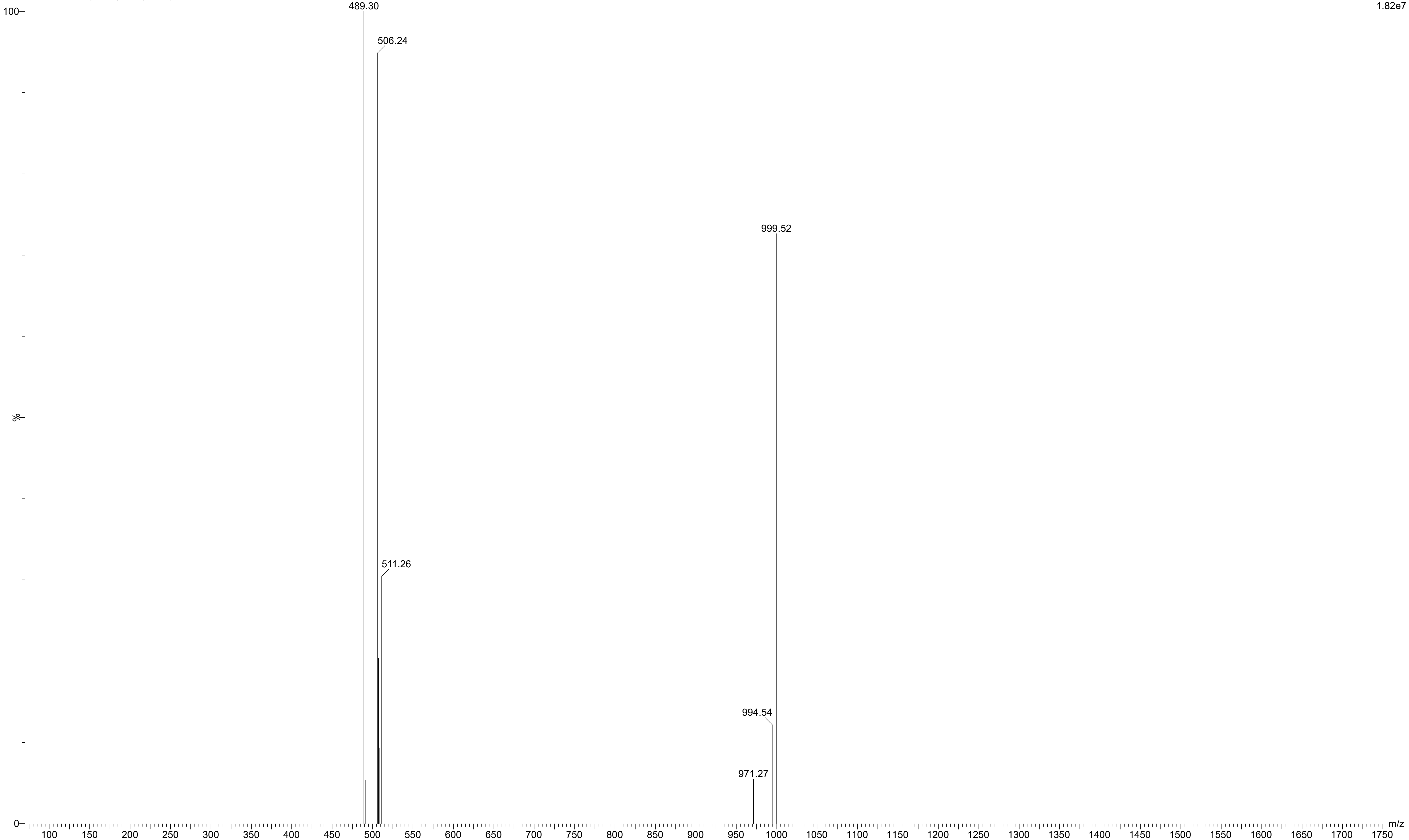

### SAI LIFESCIENCE LTD
### HPLC REPORT

Sai
make it better together

| | |
|---|---|
| Sample Name: | CCC-853-108710-001-019-ISOMER-1 |
| Sample Type | ATR |
| Vial: | 1:C,2 |
| Injection #: | 1 |
| Injection Volume: | 0.30 ul |
| Run Time: | 12.0 Minutes |
| TRF No: | ATMEDU22025-751377 |
| Date Acquired: | 18-11-2025 12:45:43 IST |
| Date Processed: | 18-11-2025 12:33:07 IST |

| | |
|---|---|
| Acquired By: | MCAnalyst |
| Sample Set Name: | 18_NOV_2025 |
| Acq. Method Set: | YMC_12M_FA_MTH_PDA |
| Processing Method: | 001_SPLT_A |
| Channel Name: | PDA Max Plot 210.0 - 400.0 |
| Proc. Chnl. Descr.: | PDA Spectrum PDA MaxPlot (190.0 [illegible] |

Column: YMC Triart C-18 1.9um,100 mm X2.1 mm
Mobile Phase A: 0.05% FA in Water
Mobile Phase B: 0.05% FA in Acetonitrile
Colum Temperature: 50°C
Flow Rate:0.5mL/min
Gradient: 0/2,2/2,6/90,9/90,9.1/2,12/2
Diluent:ACN:Water(80:20)V/V
Instrument ID:AMC-UPLC-06

#### Auto-Scaled Chromatogram

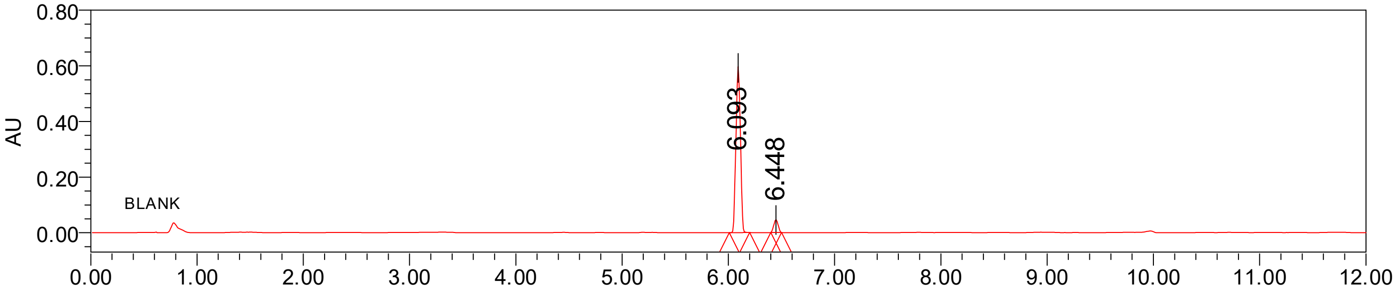

Peak Results

| | Name | RT | Area (µV*sec) | % Area |
|---|---|---|---|---|
| 1 | | 6.093 | 1749342 | 93.03 |
| 2 | | 6.448 | 131063 | 6.97 |

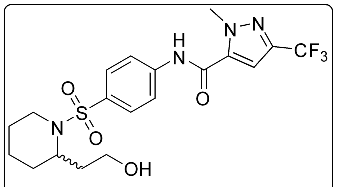

**ABS-016-Isomer-1**

Chemical Formula: $C_{19}H_{23}F_3N_4O_4S$
Exact Mass: 460.14

### SAMPLE INFORMATION

| | | | |
|---|---|---|---|
| Sample Name : | CCC-853-108710-001-019-ISOMER-1 | Acquired By: | MCAnalyst |
| | | Sample Set Name: | 18112025_c |
| Vial: | 62 | Acq. Method Set: | chiral_B_P1_1ml_MS |
| Injection #: | 1 | Processing Method: | PROCESS 004 |
| Injection Volume: | 8.00 ul | Channel Name: | 280.0nm@2 |
| Run Time: | 20.0 Minutes | Proc. Chnl. Descr.: | 2998 PDA 280.0 nm (2998 |
| | | | 18-11-2025 14:32:10 IST |
| Date Acquired: | 18-11-2025 14:02:33 IST | | |
| Date Processed: | | | |

| | | | |
|---|---|---|---|
| Sample Name : | CCC-853-108710-001-019-ISOMER-1 | MobilePhase A : | 0.1%IPAMINE in HEXANE |
| Tracker ID : | ATMEDU22025-751378 | Mobile Phase B- | ACN |
| Column Name : | CHIRALPAK IG (250*4.6mm,5µ) | | |
| Column ID : | M-ARD-CAL-025 | A B : | 70:30 |
| Flow rate : | 1.0ml/min | System Name : | AMC_HPLC_29 |
| Comment- | REF:420470 | Analyst Name: | BHUSHAN |

#### Auto-Scaled Chromatogram

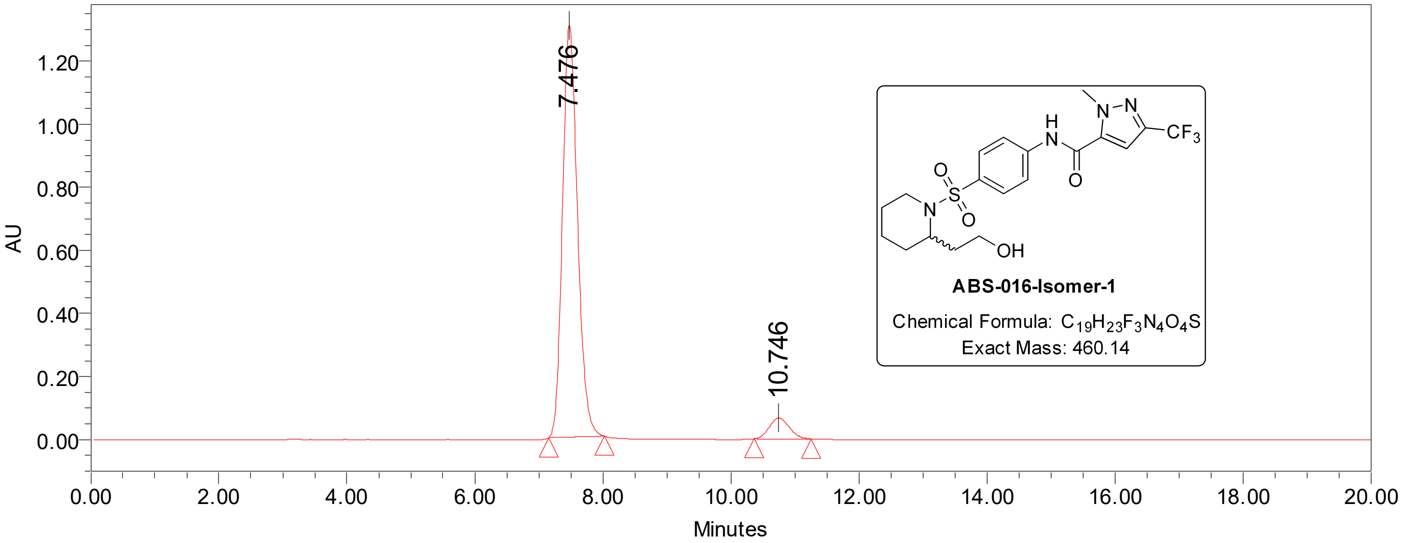

PDA Result Table

| | Name | RT | Area (µV*sec) | % Area | Height (µV) | Width (sec) | Resolution | USP Tailing |
|---|---|---|---|---|---|---|---|---|
| 1 | | 7.476 | 21209893 | 93.65 | 1305708 | 51.999 | | |
| 2 | | 10.746 | 1437638 | 6.35 | 66081 | 52.999 | | |

### Spectrum Index Plot

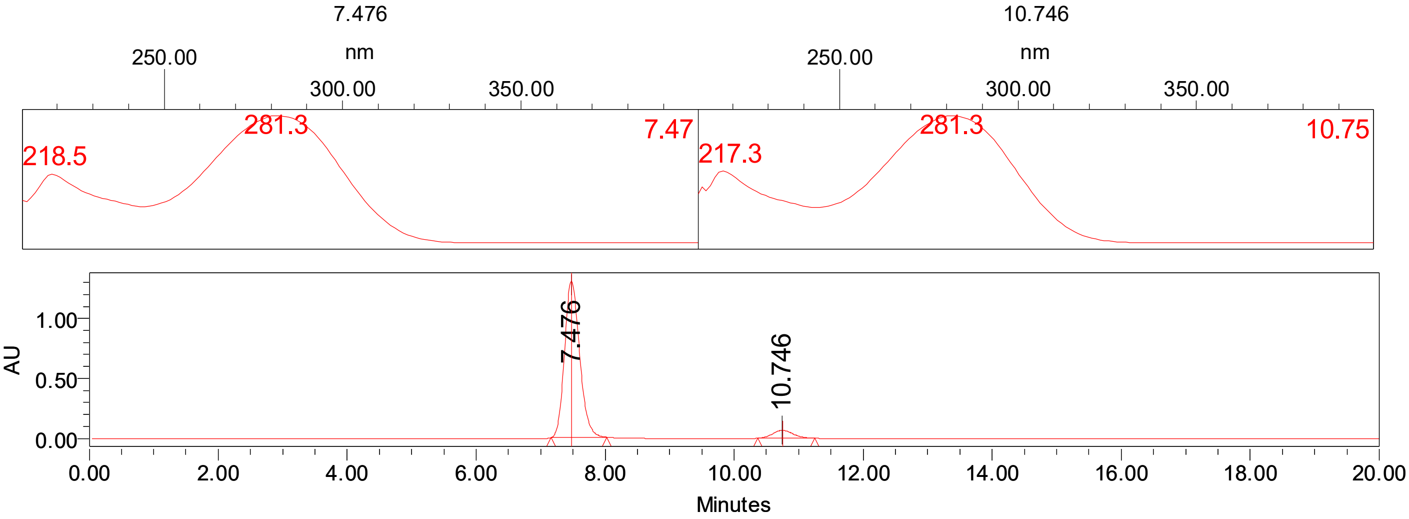

### SAMPLE INFORMATION

| | | | |
|---|---|---|---|
| Sample Name : | CCC-853-108710-001-019-ISOMER-CO | Acquired By: | MCAnalyst |
| | | Sample Set Name: | 18112025_c |
| Vial: | 60 | Acq. Method Set: | chiral_B_P1_1ml_MS |
| Injection #: | 1 | Processing Method: | PROCESS 04 |
| Injection Volume: | 8.00 ul | Channel Name: | 280.0nm |
| Run Time: | 20.0 Minutes | Proc. Chnl. Descr.: | 2998 PDA 280.0 nm (2998 |
| | | | 18-11-2025 14:44:55 IST |
| Date Acquired: | 18-11-2025 12:57:54 IST | | |
| Date Processed: | | | |

| | | | |
|---|---|---|---|
| Sample Name : | CCC-853-108710-001-019-ISOMER-CO | MobilePhase A : | 0.1%IPAMINE in HEXANE |
| Tracker ID : | ATMEDU22025-751390+751378 | Mobile Phase B- | ACN |
| Column Name : | CHIRALPAK IG (250*4.6mm,5µ) | | |
| Column ID : | M-ARD-CAL-025 | A B : | 70:30 |
| Flow rate : | 1.0ml/min | System Name : | AMC_HPLC_29 |
| Comment- | REF:420470 | Analyst Name: | BHUSHAN |

**Auto-Scaled Chromatogram**

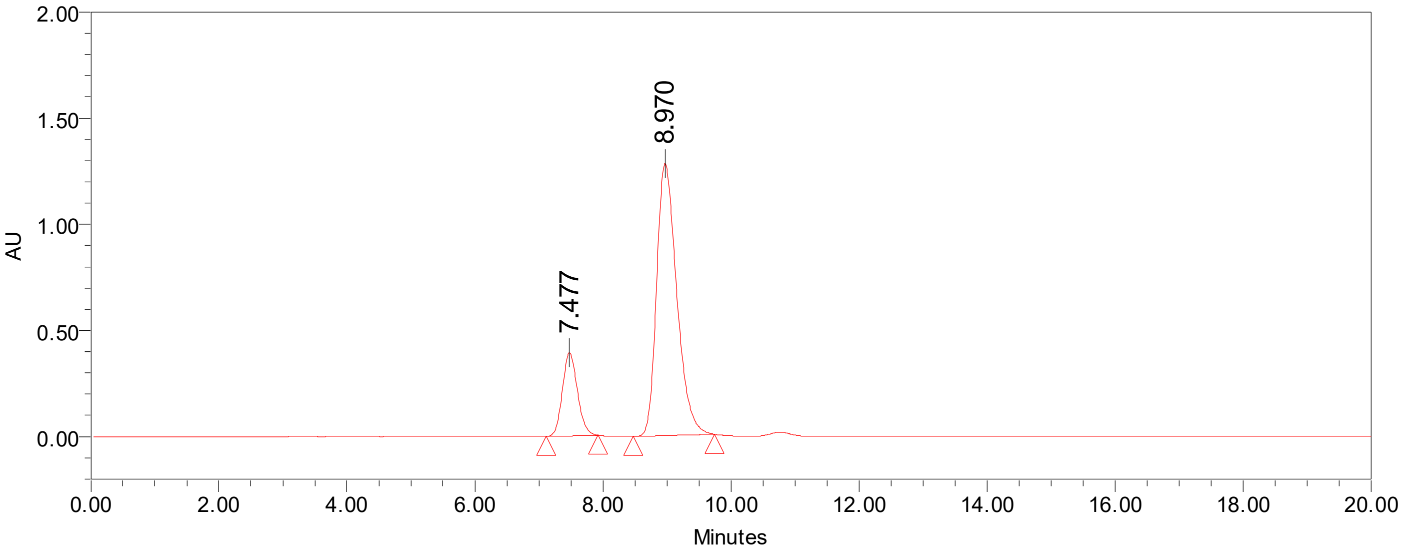

PDA Result Table

| | Name | RT | Area (µV*sec) | % Area | Height (µV) | Width (sec) | Resolution | USP Tailing |
|---|---|---|---|---|---|---|---|---|
| 1 | | 7.477 | 6370521 | 18.53 | 391810 | 48.999 | | |
| 2 | | 8.970 | 28007177 | 81.47 | 1281636 | 75.999 | | |

### Spectrum Index Plot

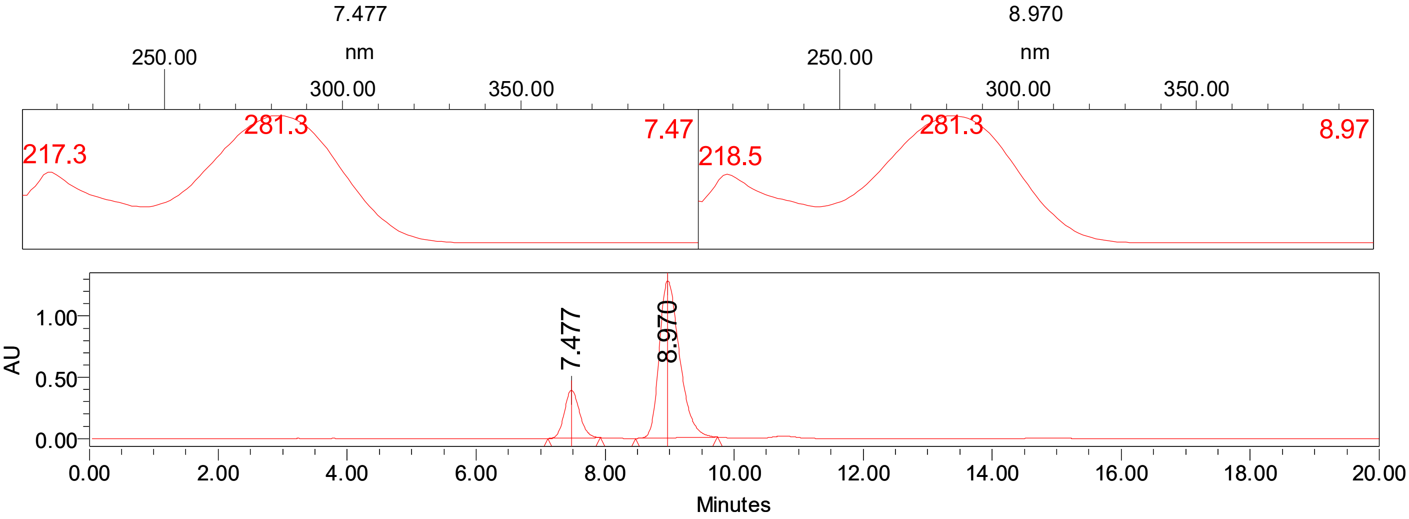

CCC-853-108710-001-019_ISOMER_1 #621 RT: 3.20 AV: 1 SM: 11G NL: 1.19E7
T: FTMS + p ESI Full ms [400.0000-700.0000]

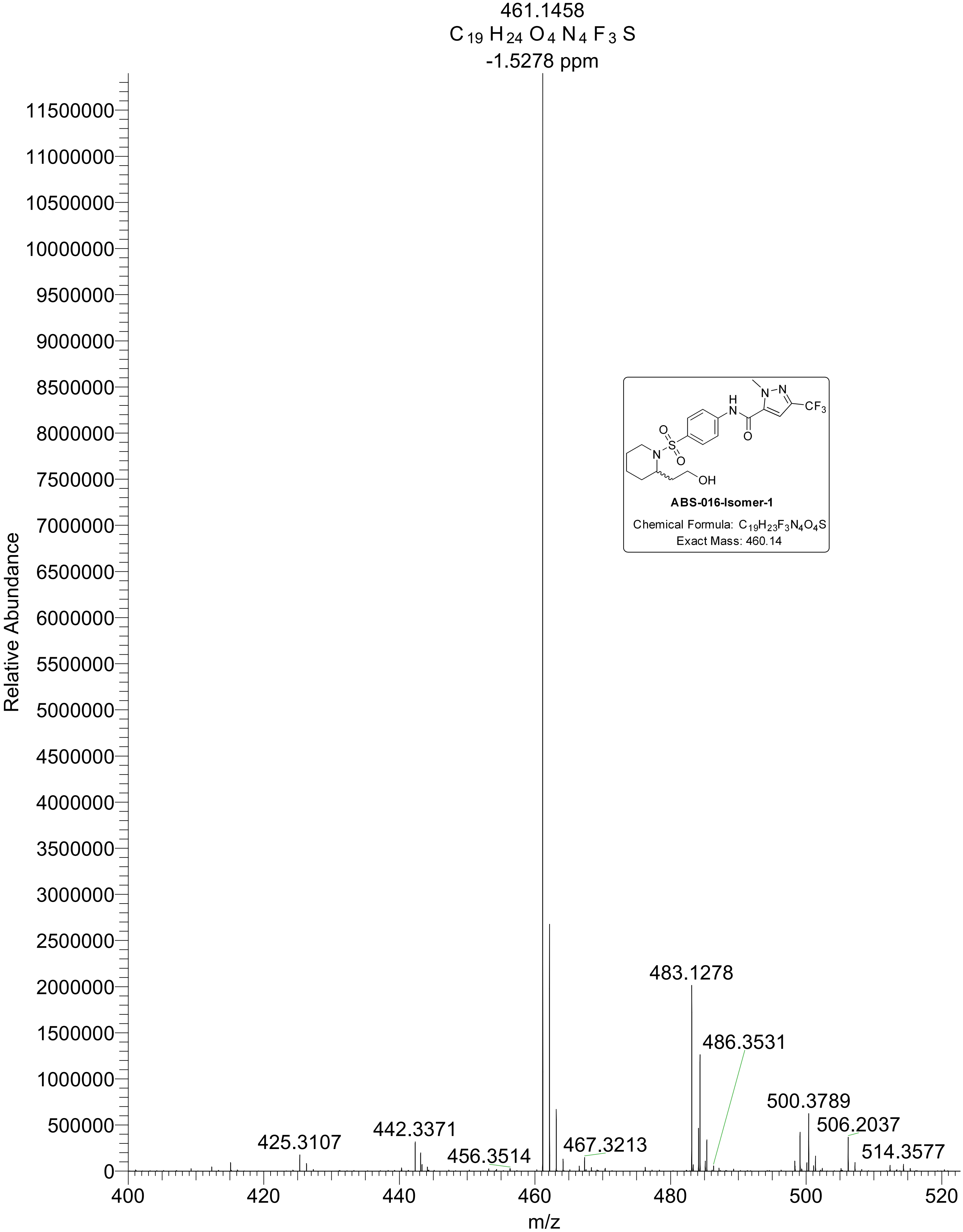

CCC-853-108710-001-019_ISOMER_1 #618 RT: 3.19 AV: 1 SM: 11G NL: 1.47E7
T: FTMS + p ESI Full ms [400.0000-700.0000]

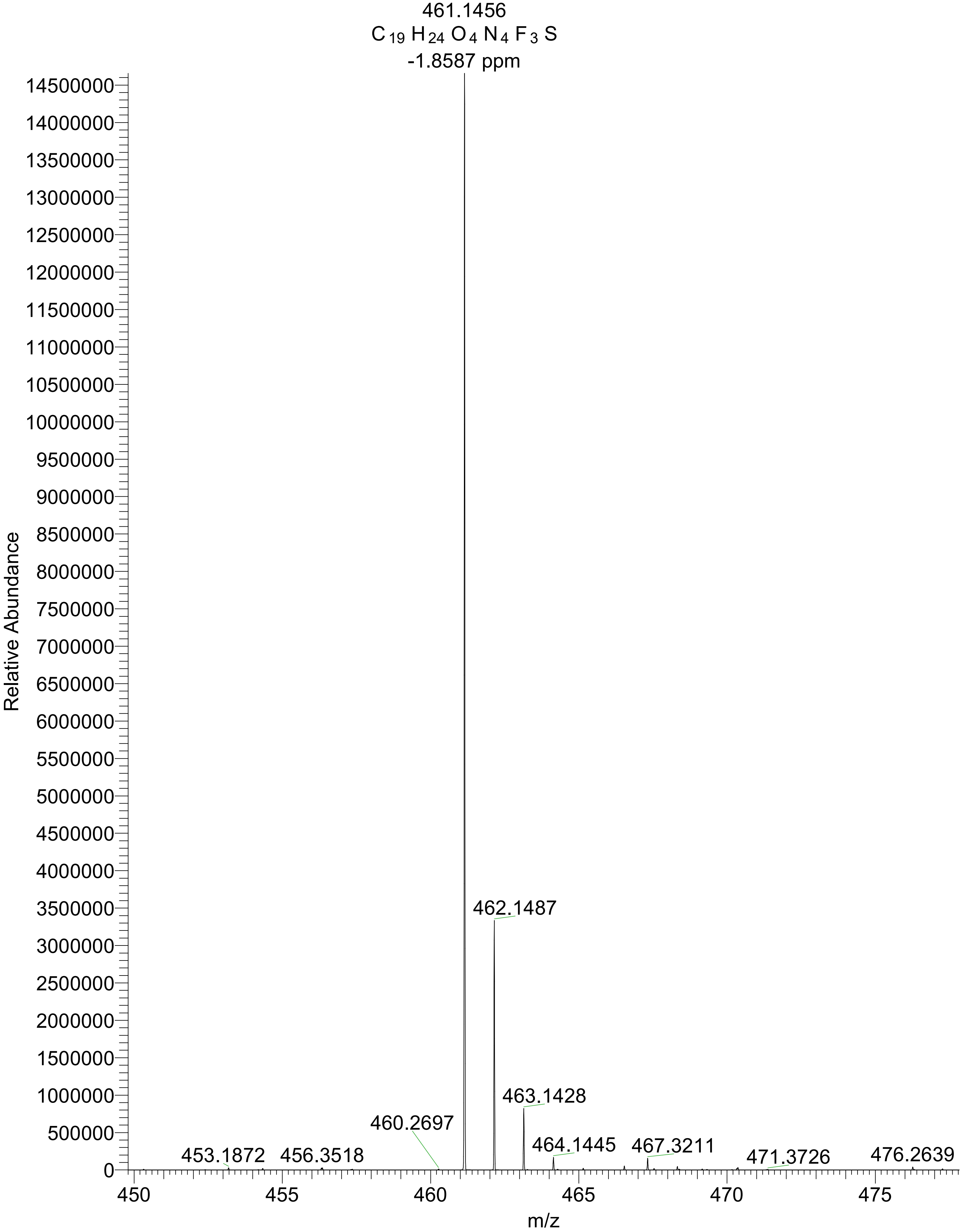

105809-001-021-ISOMER2{ATMEDU22023-420782}
1H DMSO-D6
10-10-2023(015)

Sai
Make it better together

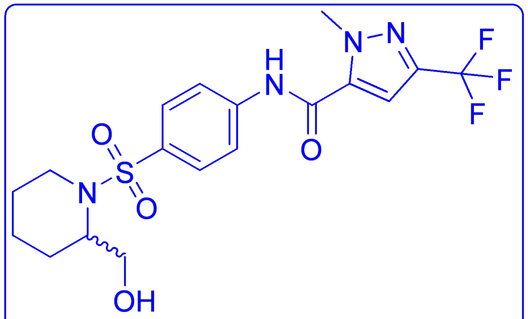

**ABS-004**

Chemical Formula: $C_{18}H_{21}F_3N_4O_4S$
Exact Mass: 446.12

**Current Data Parameters**

| | |
|---|---|
| NAME | 420782 |
| EXPNO | 1 |
| PROCNO | 1 |

**F2 - Acquisition Parameters**

| | | |
|---|---|---|
| Date_ | 20231010 | |
| Time | 13.40 | h |
| INSTRUM | Avance Neo Nanobay 400MHz | |
| PROBHD | Z163739_0392 ( | |
| PULPROG | zg30 | |
| TD | 65536 | |
| SOLVENT | DMSO | |
| NS | 32 | |
| DS | 0 | |
| SWH | 8620.689 | Hz |
| FIDRES | 0.263083 | Hz |
| AQ | 3.8010881 | sec |
| RG | 101 | |
| DW | 58.000 | usec |
| DE | 13.14 | usec |
| TE | 295.6 | K |
| D1 | 1.00000000 | sec |
| TD0 | 1 | |
| SFO1 | 400.3024719 | MHz |
| NUC1 | 1H | |
| P0 | 2.67 | usec |
| P1 | 8.00 | usec |
| PLW1 | 23.41300011 | W |

**F2 - Processing parameters**

| | | |
|---|---|---|
| SI | 65536 | |
| SF | 400.3000014 | MHz |
| WDW | EM | |
| SSB | 0 | |
| LB | 0.30 | Hz |
| GB | 0 | |
| PC | 1.00 | |

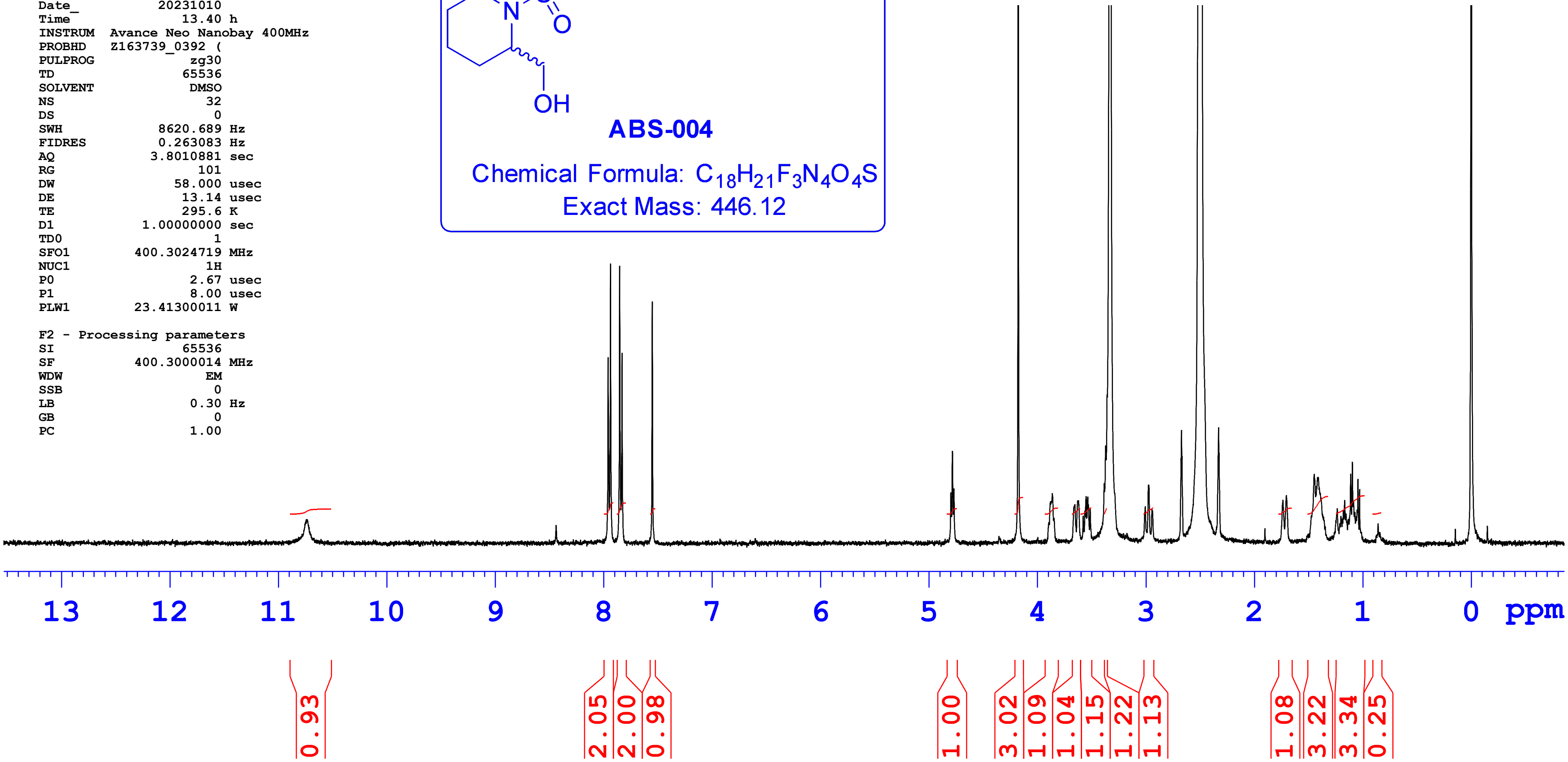

105809-001-021-ISOMER2{ATMEDU22025-648598} IN DMSO-d6
C13 EXPT
FILE NO: 171025BM094-648598
BRUKER 400MHZ
AMC-NMR-09

Sai
Make it better together

Current Data Parameters

| | |
|---|---|
| NAME | 171025BM094-648598 |
| EXPNO | 13 |
| PROCNO | 1 |

F2 - Acquisition Parameters

| | |
|---|---|
| Date_ | 20251018 |
| Time | 11.30 |
| INSTRUM | Avance |
| PROBHD | Z163739_1187 |
| PULPROG | zgpg30 |
| TD | 65536 |
| SOLVENT | DMSO |
| NS | 5000 |
| DS | 4 |
| SWH | 23809.524 |
| FIDRES | 0.726609 |
| AQ | 1.3762560 |
| RG | 101 |
| DW | 0.000 |
| DE | 6.50 |
| TE | 298.1 |
| D1 | 2.00000000 |
| D11 | 0.03000000 |
| TD0 | 1 |
| SFO1 | 100.6731249 |
| NUC1 | 13C |
| P0 | 2.67 |
| P1 | 8.00 |
| PLW1 | 104.70000000 |
| SFO2 | 400.3316013 |
| NUC2 | 1H |
| CPDPRG2 | waltz65 |
| PCPD2 | 90.00 |
| PLW2 | 24.17200000 |
| PLW12 | 0.19099000 |
| PLW13 | 0.09606600 |

F2 - Processing parameters

| | |
|---|---|
| SI | 32768 |
| SF | 100.6630586 MHz |
| WDW | EM |
| SSB | 0 |
| LB | 2.00 Hz |
| GB | 0 |
| PC | 1.40 |

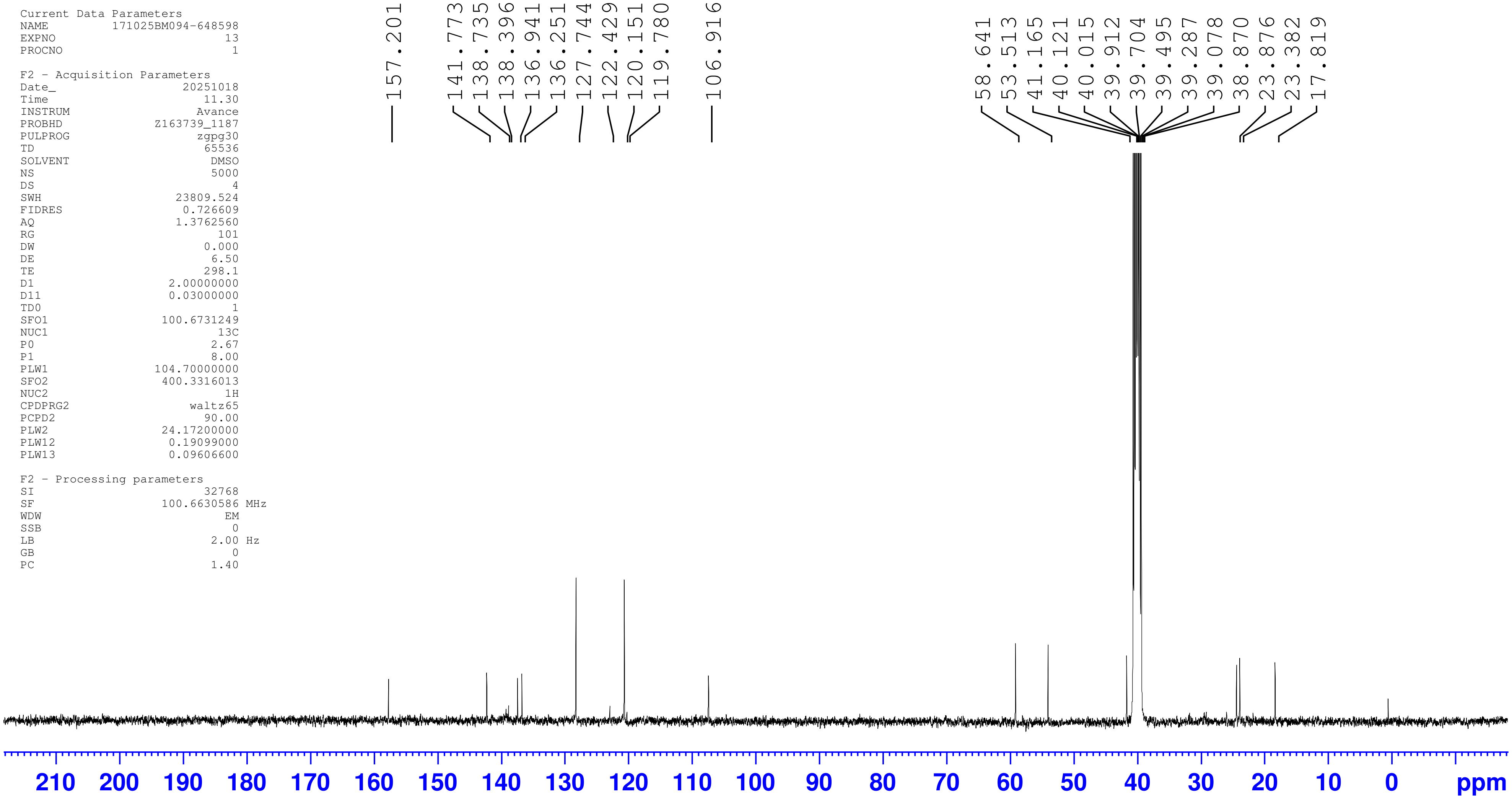

10102023_008A

3: Diode Array
Range: 6.247e+1

| Time | Height | Area | Area% |
| --- | --- | --- | --- |
| 1.57 | 170303 | 1762.42 | 0.19 |
| 1.75 | 162271 | 2180.73 | 0.24 |
| 1.83 | 62408216 | 891998.31 | 98.26 |
| 1.98 | 635163 | 9007.60 | 0.99 |
| 2.14 | 224881 | 2802.51 | 0.31 |

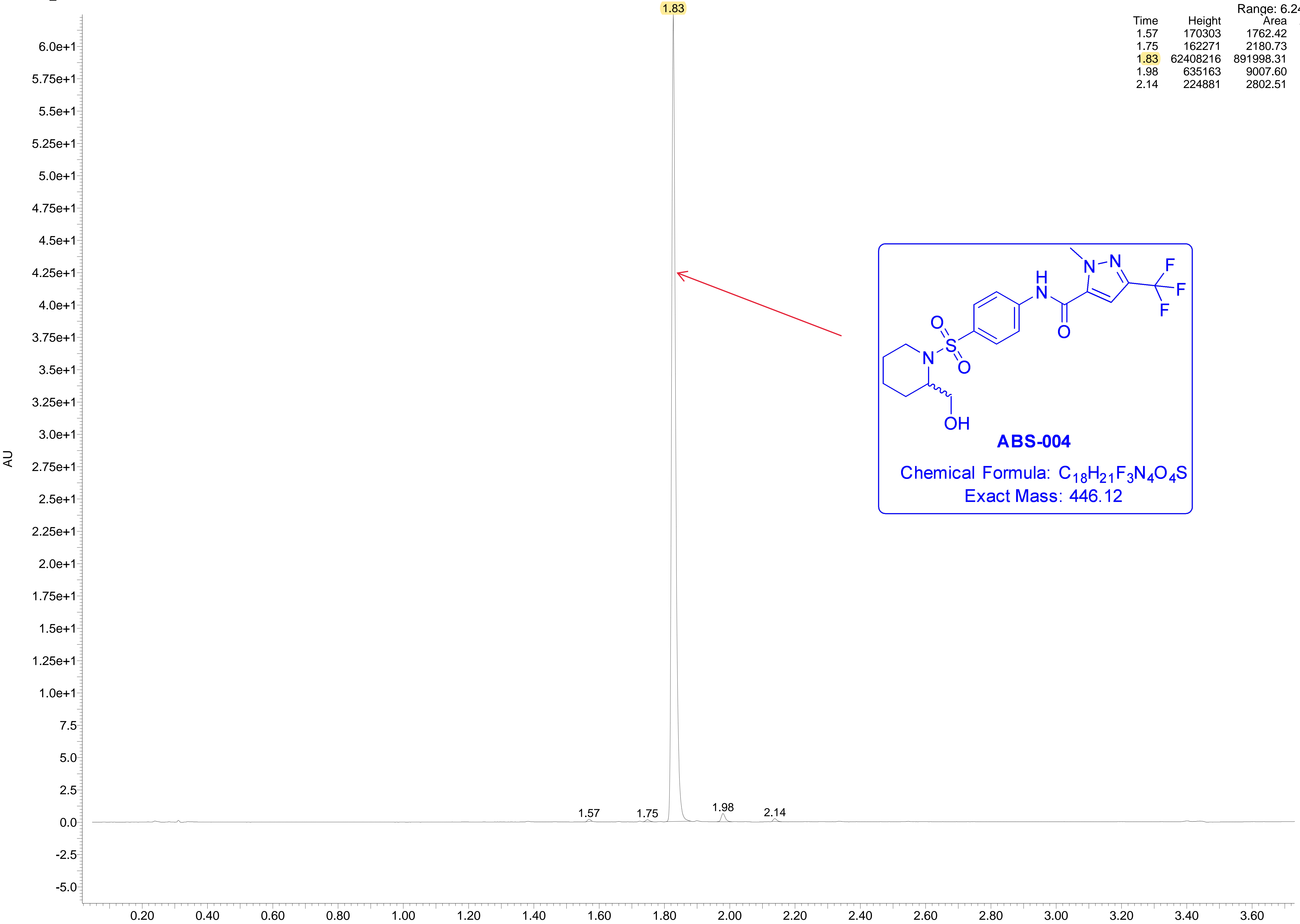

10102023_008A

1: MS2 ES+
TIC
1.23e8

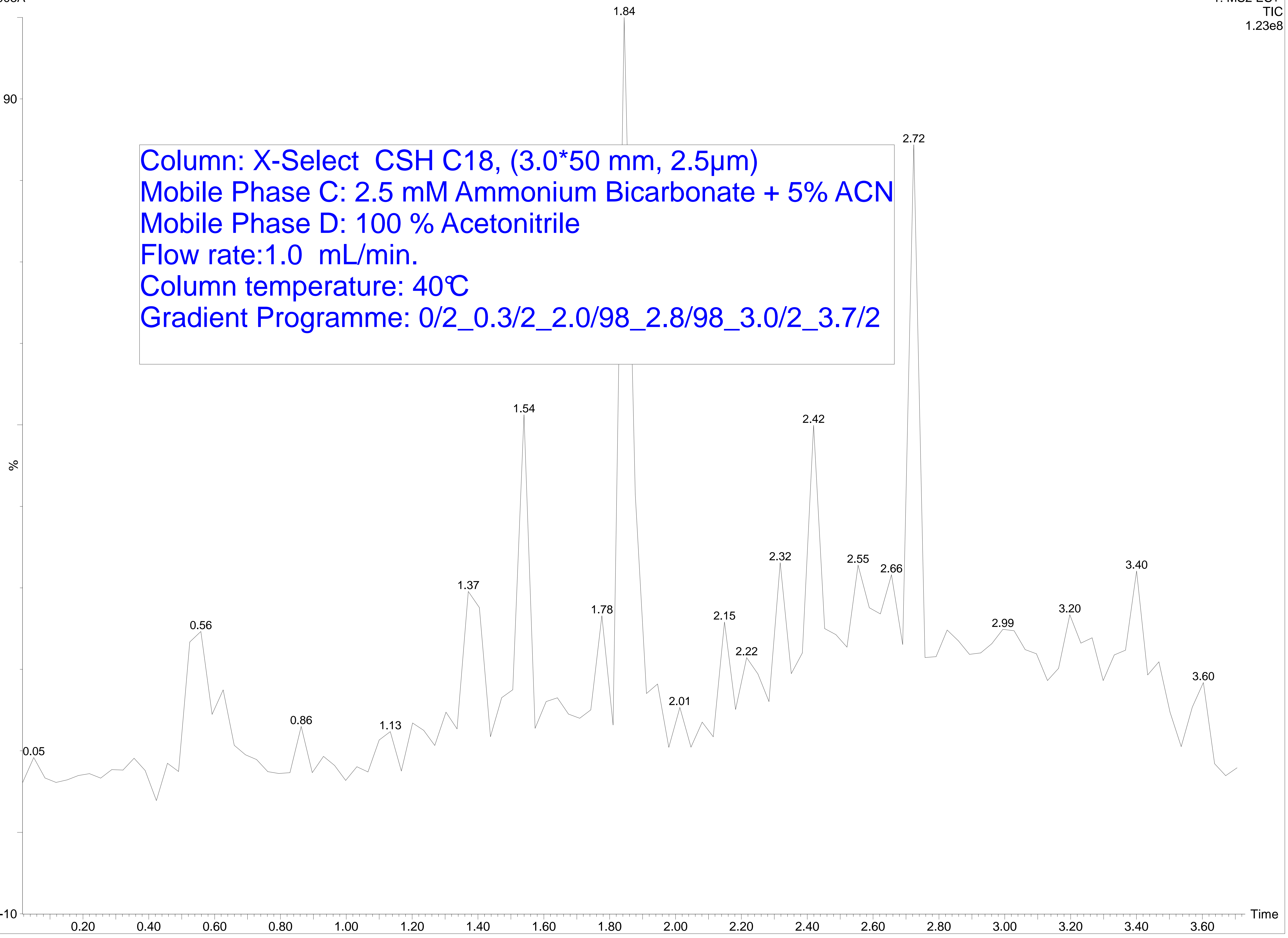

Column: X-Select CSH C18, (3.0*50 mm, 2.5µm)
Mobile Phase C: 2.5 mM Ammonium Bicarbonate + 5% ACN
Mobile Phase D: 100 % Acetonitrile
Flow rate:1.0 mL/min.
Column temperature: 40°C
Gradient Programme: 0/2_0.3/2_2.0/98_2.8/98_3.0/2_3.7/2

10102023_008A 47 (1.573)

1: MS2 ES+
1.00e6

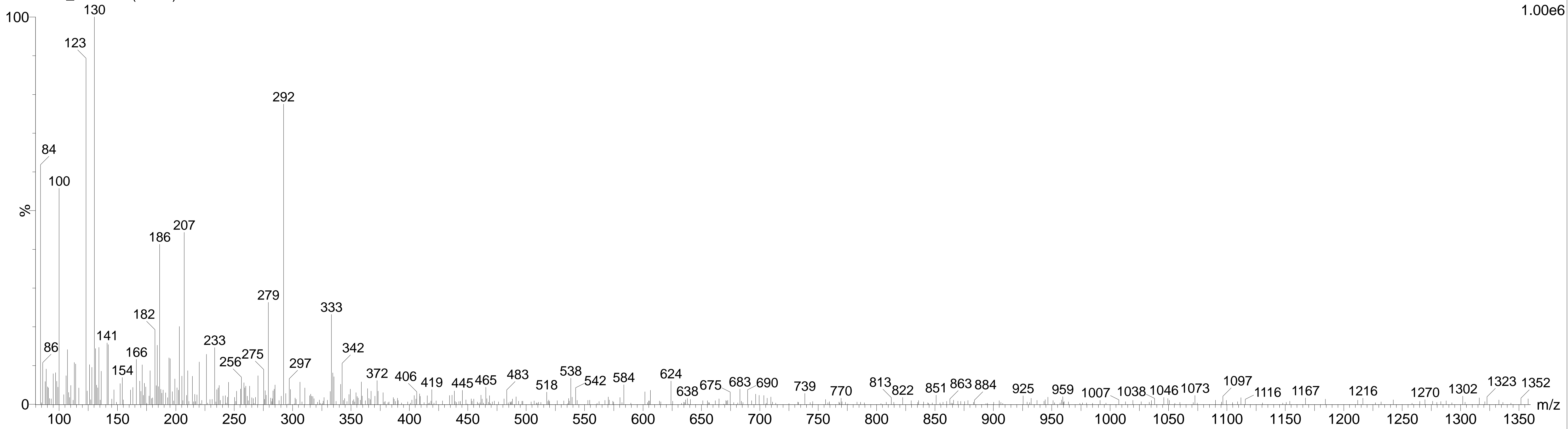

10102023_008A 52 (1.743)

1: MS2 ES+
1.48e6

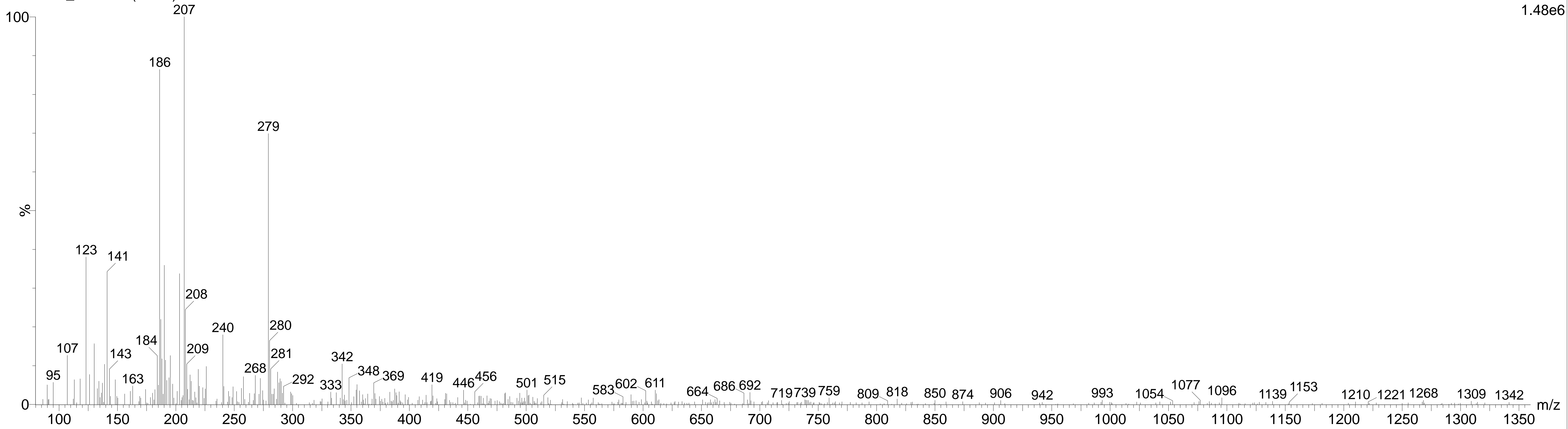

10102023_008A 55 (1.844)

1: MS2 ES+
2.64e7

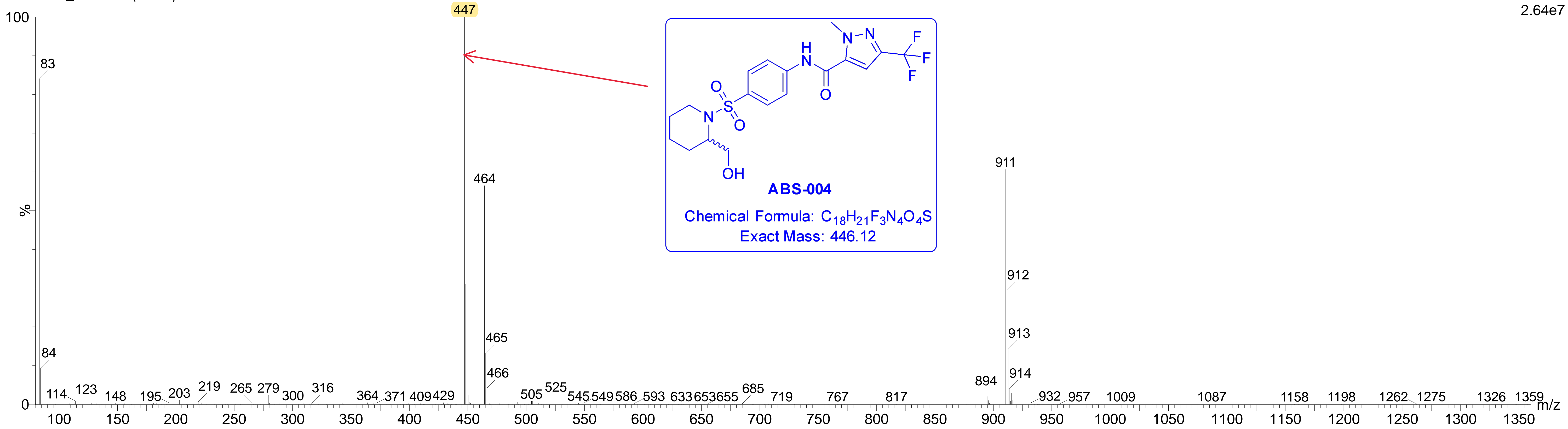

10102023_008A 59 (1.979)

1: MS2 ES+
5.06e5

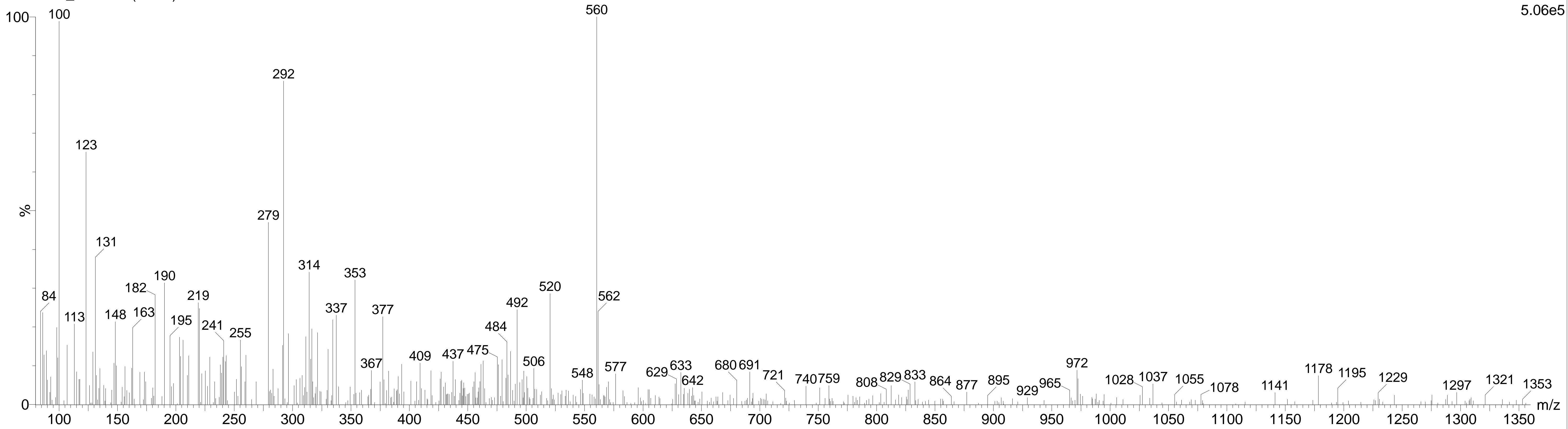

10102023_008A 64 (2.149)

1: MS2 ES+
3.38e6

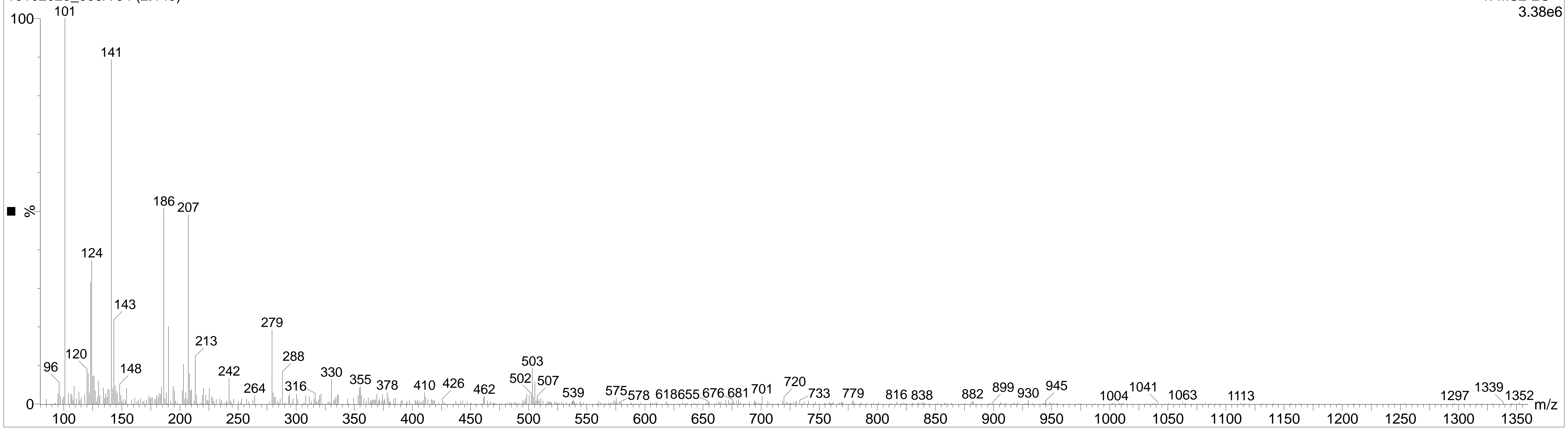

### SAI LIFE SCIENCES LTD

Sai Make it better together

#### HPLC REPORT

##### Sample Information

| | |
|---|---|
| Acquired by | : Admin |
| Date Acquired | : 10/10/2023 08:40:43 |
| Sample Name | : ATR |
| Sample ID | : 105809-001-021-ISOMER2 |
| Data File | : 022.lcd |
| Method File | :X BRIDGE-ABC-18MIN_DEG.lcm |
| AR number | :ATMEDU22023-420779 |

Method:- BASIC Routine 18 min<br>
Column : X-Bridge C18 (4.6*150) mm 5u<br>
Mobile Phase: A - 5 mM Ammonium bicarbonate in water<br>
B - Acetonitrile<br>
Inj Volume; 5.0µL,<br>
Flow Rate: 1.0 mL/minute<br>
Gradient program: Time(min)/ B Conc. :

| | | | |
|---|---|---|---|
| 0.01 | Pumps | Pump B Conc. | 5 |
| 1.00 | Pumps | Pump B Conc. | 5 |
| 8.00 | Pumps | Pump B Conc. | 100 |
| 12.00 | Pumps | Pump B Conc. | 100 |
| 14.10 | Pumps | Pump B Conc. | 5 |
| 18.00 | Pumps | Pump B Conc. | 5 |
| 18.00 | Controller | Stop | |

##### Chromatogram

ATR D:\HPLC-13\DATA2\2023\OCT\10\Samples\022.lcd

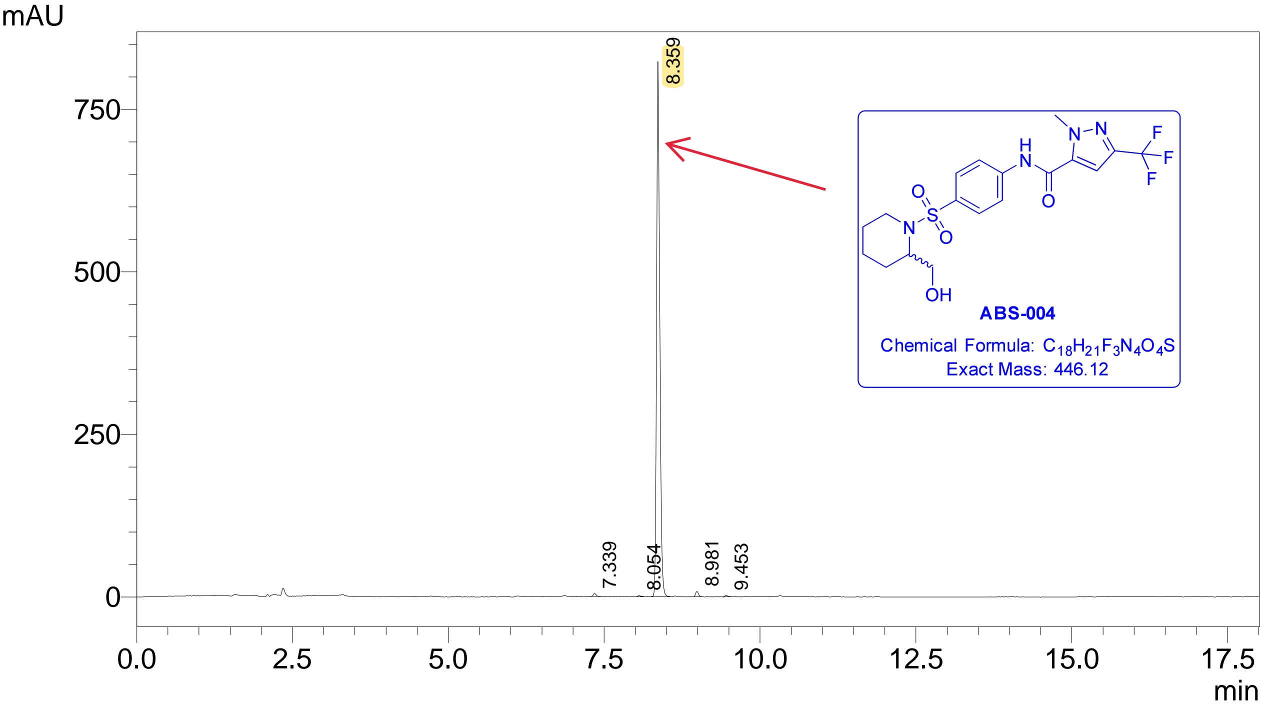

1 PDA Multi 1 / 210nm - 400nm 4nm

##### PeakTable

PDA Ch1 210nm - 400nm 4nm

| Peak# | Ret. Time | Area | Area % | Peak Purity Index |
|---|---|---|---|---|
| 1 | 7.339 | 15199 | 0.520 | 0.99924 |

| Peak# | Ret. Time | Area | Area % | Peak Purity Index |
| --- | --- | --- | --- | --- |
| 2 | 8.054 | 3953 | 0.135 | 0.99275 |
| 3 | 8.359 | 2870856 | 98.296 | 1.00000 |
| 4 | 8.981 | 25346 | 0.868 | 0.99974 |
| 5 | 9.453 | 5264 | 0.180 | 0.99731 |
| Total | | 2920620 | 100.000 | |

### SAMPLE INFORMATION

| | | | |
|---|---|---|---|
| Sample Name : | 105809-001-021-ISOMER2+1 | Acquired By: | MCAnalyst |
| | | Sample Set Name: | 10102023 C |
| Vial: | 97 | Acq. Method Set: | chiral_ A_ 1ml_MS |
| Injection #: | 1 | Processing Method: | PROCESS PRO 001 |
| Injection Volume: | 20.00 ul | Channel Name: | 280.0nm |
| Run Time: | 20.0 Minutes | Proc. Chnl. Descr.: | 2998 PDA 280.0 nm (2998 |
| Date Acquired: | 10-10-2023 11:45:05 IST | | |
| Date Processed: | 10-10-2023 12:41:31 IST | | |

| | | | |
|---|---|---|---|
| Sample Name : | 105809-001-021-ISOMER2+1 | MobilePhase A : | 0.1%F.A in n-Hexane |
| Tracker ID : | ATMEDU22023-420780+420771 | MobilePhase B : | DCM:IPA(1:1) |
| Column Name : | CHIRALPAK- IC (250X4.6 mm, 5µm) | A B : | 60:40 |
| Column ID : | M-ARD-CAL/OLD-005 | System Name : | AMC_HPLC_18 |
| Flow rate : | 1.0ML/MIN | Analyst Name : | GPS |
| Comments : | REF PURITY:(379104) | | |

**Auto-Scaled Chromatogram**

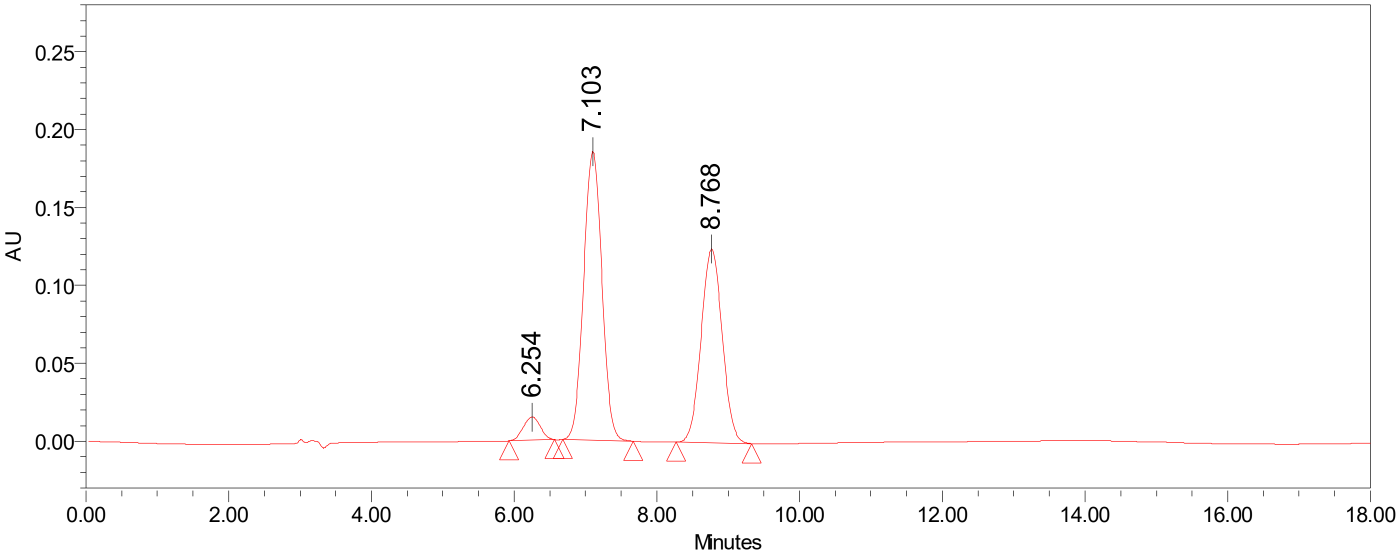

PDA Result Table

| | Name | RT | Area (µV*sec) | % Area | Width (sec) | Resolution |
|---|---|---|---|---|---|---|
| 1 | | 6.254 | 245855 | 4.03 | 38.499 | |
| 2 | | 7.103 | 3295078 | 54.06 | 58.999 | |
| 3 | | 8.768 | 2554350 | 41.91 | 63.499 | |

### SAMPLE INFORMATION

| | | | |
|---|---|---|---|
| Sample Name : | 105809-001-021-ISOMER2 | Acquired By: | MCAnalyst |
| | | Sample Set Name: | 10102023 C |
| Vial: | 98 | Acq. Method Set: | chiral_ A_ 1ml_MS |
| Injection #: | 1 | Processing Method: | PROCESS PRO 001 |
| Injection Volume: | 20.00 ul | Channel Name: | 280.0nm |
| Run Time: | 20.0 Minutes | Proc. Chnl. Descr.: | 2998 PDA 280.0 nm (2998 |
| Date Acquired: | 10-10-2023 11:03:22 IST | | |
| Date Processed: | 10-10-2023 12:59:38 IST | | |

| | | | |
|---|---|---|---|
| Sample Name : | 105809-001-021-ISOMER2 | MobilePhase A : | 0.1%F.A in n-Hexane |
| Tracker ID : | ATMEDU22023-420480 | MobilePhase B : | DCM:IPA(1:1) |
| Column Name : | CHIRALPAK- IC (250X4.6 mm, 5µm) | A B : | 60:40 |
| Column ID : | M-ARD-CAL/OLD-005 | System Name : | AMC_HPLC_18 |
| Flow rate : | 1.0ML/MIN | Analyst Name : | GPS |
| Comments : | REF PURITY:(379104) | | |

**Auto-Scaled Chromatogram**

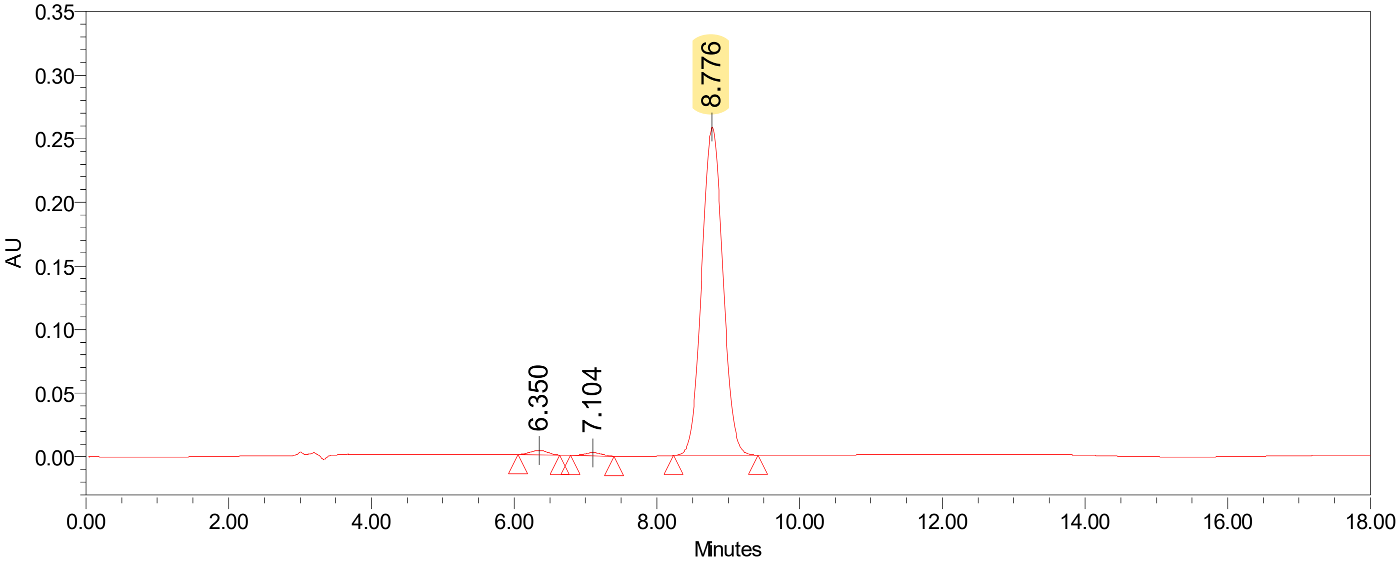

PDA Result Table

| | Name | RT | Area (µV*sec) | % Area | Width (sec) | Resolution |
|---|---|---|---|---|---|---|
| 1 | | 6.350 | 54895 | 1.01 | 34.499 | |
| 2 | | 7.104 | 39791 | 0.73 | 36.499 | |
| 3 | | 8.776 | 5325114 | 98.25 | 70.999 | |

### SAMPLE INFORMATION

| | | | |
|---|---|---|---|
| Sample Name : | 105809-001-021-ISOMER1 | Acquired By: | MCAnalyst |
| | | Sample Set Name: | 10102023 C |
| Vial: | 99 | Acq. Method Set: | chiral_ A_ 1ml_MS |
| Injection #: | 1 | Processing Method: | PROCESS PRO 001 |
| Injection Volume: | 20.00 ul | Channel Name: | 280.0nm |
| Run Time: | 20.0 Minutes | Proc. Chnl. Descr.: | 2998 PDA 280.0 nm (2998 |
| Date Acquired: | 10-10-2023 11:24:14 IST | | |
| Date Processed: | 10-10-2023 12:59:17 IST | | |

| | | | |
|---|---|---|---|
| Sample Name : | 105809-001-021-ISOMER1 | MobilePhase A : | 0.1%F.A in n-Hexane |
| Tracker ID : | ATMEDU22023-420771 | MobilePhase B : | DCM:IPA(1:1) |
| Column Name : | CHIRALPAK- IC (250X4.6 mm, 5µm) | A B : | 60:40 |
| Column ID : | M-ARD-CAL/OLD-005 | System Name : | AMC_HPLC_18 |
| Flow rate : | 1.0ML/MIN | Analyst Name : | GPS |
| Comments : | REF PURITY:(379104) | | |

#### Auto-Scaled Chromatogram

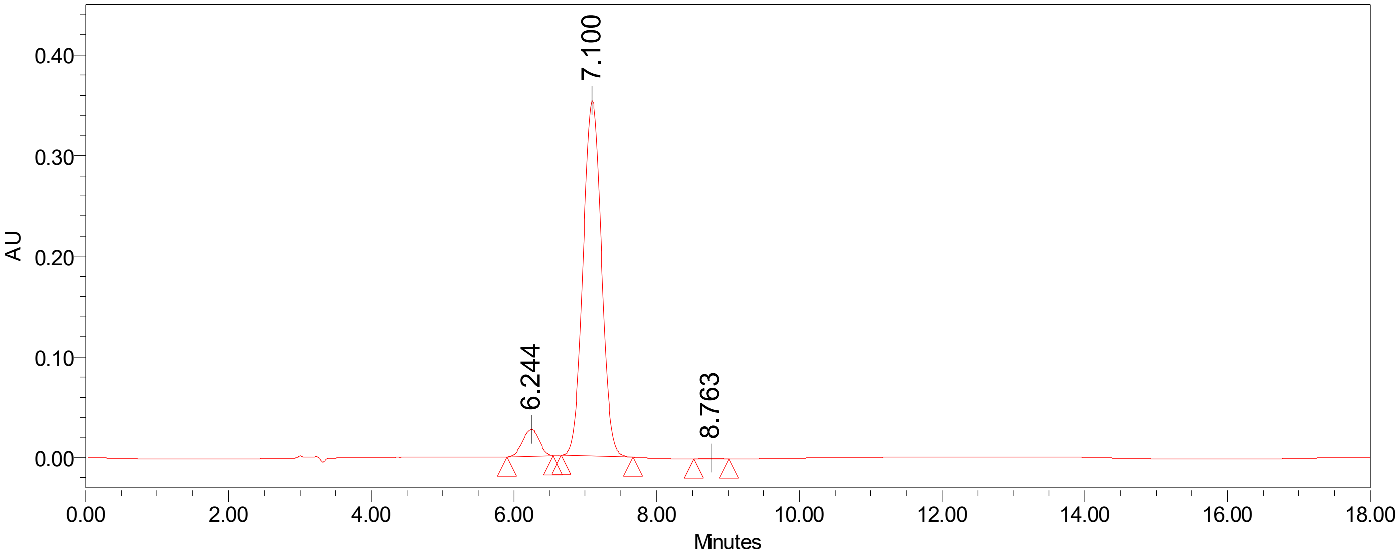

PDA Result Table

| | Name | RT | Area (µV*sec) | % Area | Width (sec) | Resolution |
|---|---|---|---|---|---|---|
| 1 | | 6.244 | 428766 | 6.36 | 38.999 | |
| 2 | | 7.100 | 6306570 | 93.50 | 59.999 | |
| 3 | | 8.763 | 9390 | 0.14 | 30.000 | |

105809-001-021-ISOMER2 #778-836 RT: 1.36-1.44 AV: 14 NL: 5.12E7
T: FTMS + c ESI Full ms [100.0000-800.0000]

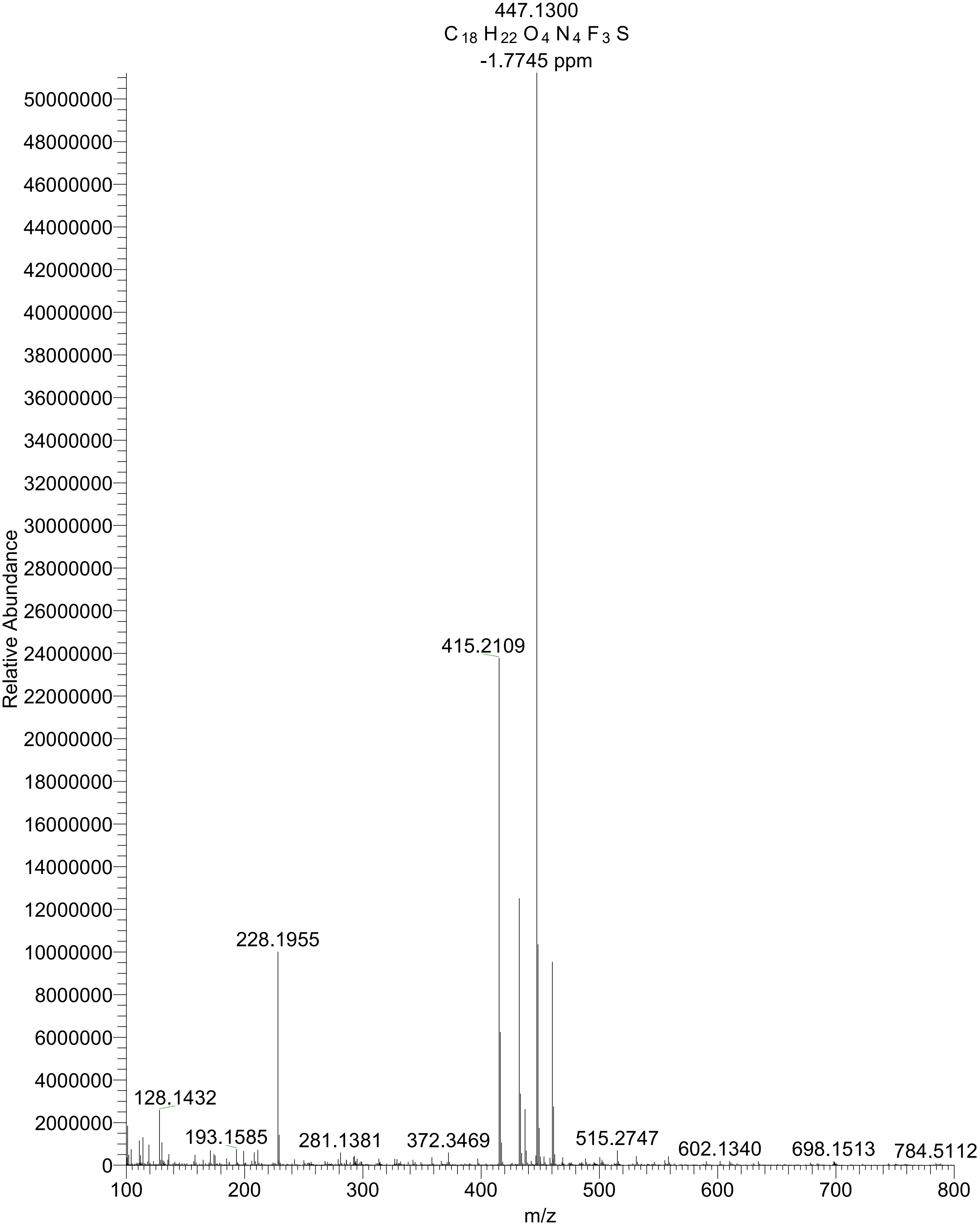

105809-001-021-ISOMER2 #778-836 RT: 1.36-1.44 AV: 14 NL: 5.12E7
T: FTMS + c ESI Full ms [100.0000-800.0000]

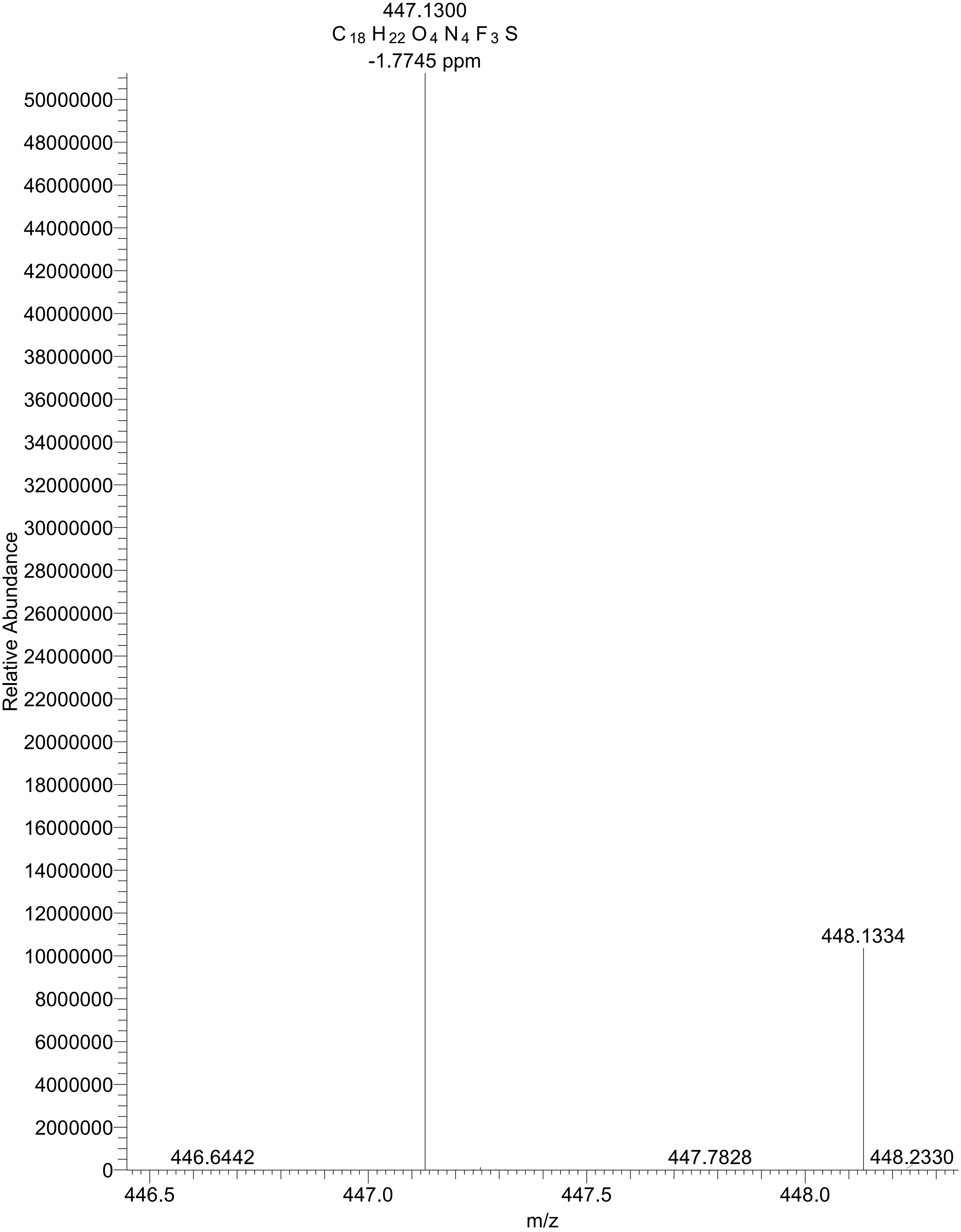

CCC-853-108710-001-007-ISOMER-1{ATMEDU22025-727657} IN DMSO-d6
FILE NO. 111125BM046
BRUKER 400 MHz
AMC-NMR-008

Sai
Make it better together

Current Data Parameters

| | |
|---|---|
| NAME | 111125BM046- 727657 |
| EXPNO | 200 |
| PROCNO | 1 |

F2 - Acquisition Parameters

| | | |
|---|---|---|
| Date_ | 20251111 | |
| Time | 13.28 | h |
| INSTRUM | Avance Neo | |
| PROBHD | Z163739_1157 | |
| PULPROG | zg30 | |
| TD | 32668 | |
| SOLVENT | DMSO | |
| NS | 64 | |
| DS | 0 | |
| SWH | 8196.721 | Hz |
| FIDRES | 0.501820 | Hz |
| AQ | 1.9927480 | sec |
| RG | 101 | |
| DW | 61.000 | usec |
| DE | 13.89 | usec |
| TE | 298.1 | K |
| D1 | 2.00000000 | sec |
| TD0 | 1 | |
| SFO1 | 400.2324714 | MHz |
| NUC1 | 1H | |
| P0 | 2.67 | usec |
| P1 | 8.00 | usec |
| PLW1 | 21.11700000 | W |

F2 - Processing parameters

| | | |
|---|---|---|
| SI | 65536 | |
| SF | 400.2300030 | MHz |
| WDW | EM | |
| SSB | 0 | |
| LB | 0.30 | Hz |
| GB | 0 | |
| PC | 1.00 | |

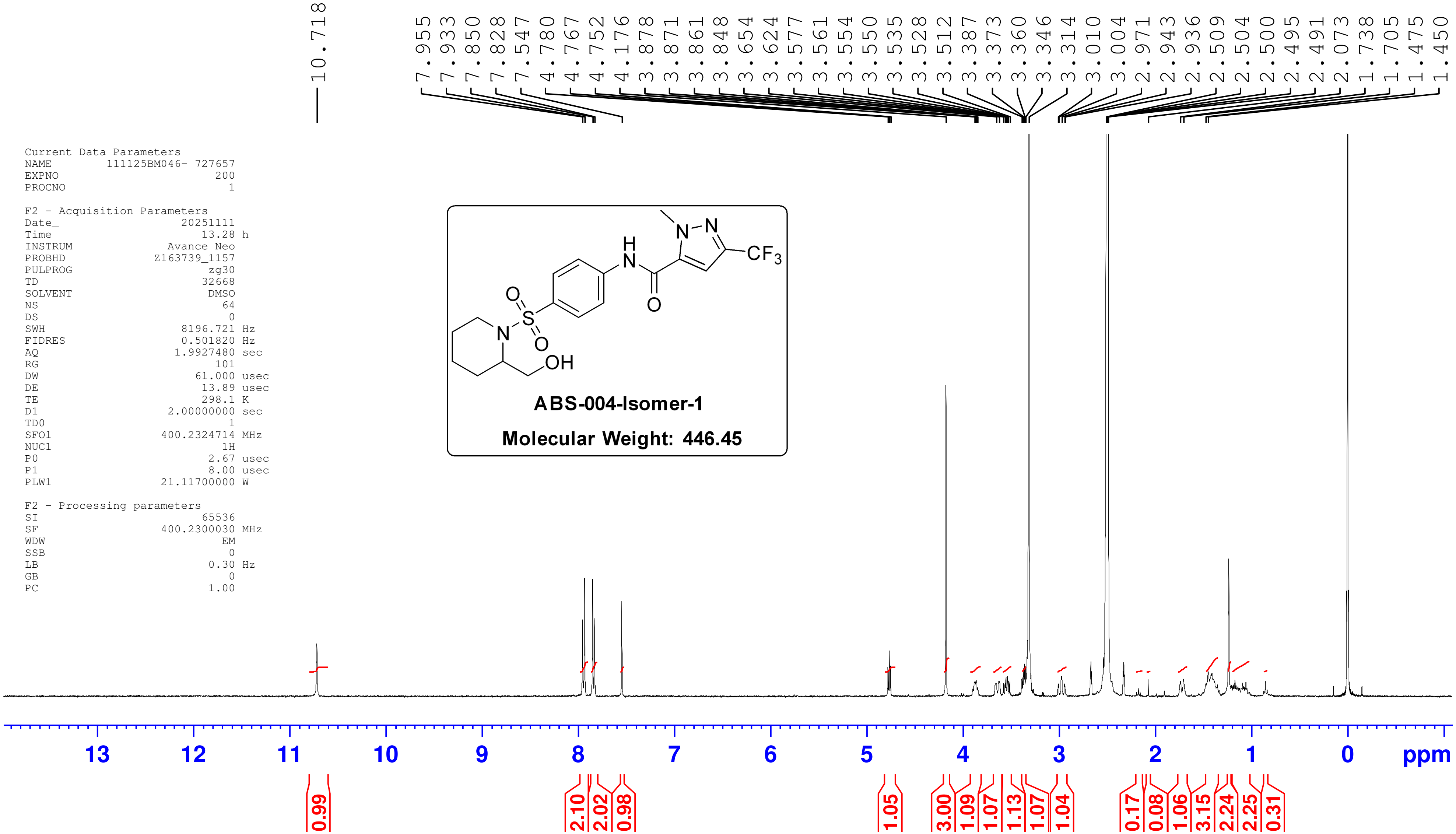

**ABS-004-Isomer-1**

**Molecular Weight: 446.45**

CCC-853-108710-001-007{ATMEDU22025-747738}
13C IN DMSO-d6
FILE NO 171125BM106
BRUKER 400MHz
AMC-NMR-009

Sai
Make it better together

**Current Data Parameters**

| | |
|---|---|
| NAME | 171125BM106-747738 |
| EXPNO | 10 |
| PROCNO | 1 |

**F2 - Acquisition Parameters**

| | | |
|---|---|---|
| Date_ | 20251118 | |
| Time | 6.47 | h |
| INSTRUM | Avance | |
| PROBHD | Z163739_1187 | |
| PULPROG | zgpg30 | |
| TD | 65536 | |
| SOLVENT | DMSO | |
| NS | 1500 | |
| DS | 4 | |
| SWH | 23809.524 | Hz |
| FIDRES | 0.726609 | Hz |
| AQ | 1.3762560 | sec |
| RG | 101 | |
| DW | 21.000 | usec |
| DE | 6.50 | usec |
| TE | 298.2 | K |
| D1 | 2.00000000 | sec |
| D11 | 0.03000000 | sec |
| TD0 | 1 | |
| SFO1 | 100.6731249 | MHz |
| NUC1 | 13C | |
| P0 | 2.67 | usec |
| P1 | 8.00 | usec |
| PLW1 | 104.70000000 | W |
| SFO2 | 400.3316013 | MHz |
| NUC2 | 1H | |
| CPDPRG2 | waltz65 | |
| PCPD2 | 90.00 | usec |
| PLW2 | 24.17200000 | W |
| PLW12 | 0.19099000 | W |
| PLW13 | 0.09606600 | W |

**F2 - Processing parameters**

| | | |
|---|---|---|
| SI | 32768 | |
| SF | 100.6631092 | MHz |
| WDW | EM | |
| SSB | 0 | |
| LB | 1.00 | Hz |
| GB | 0 | |
| PC | 1.40 | |

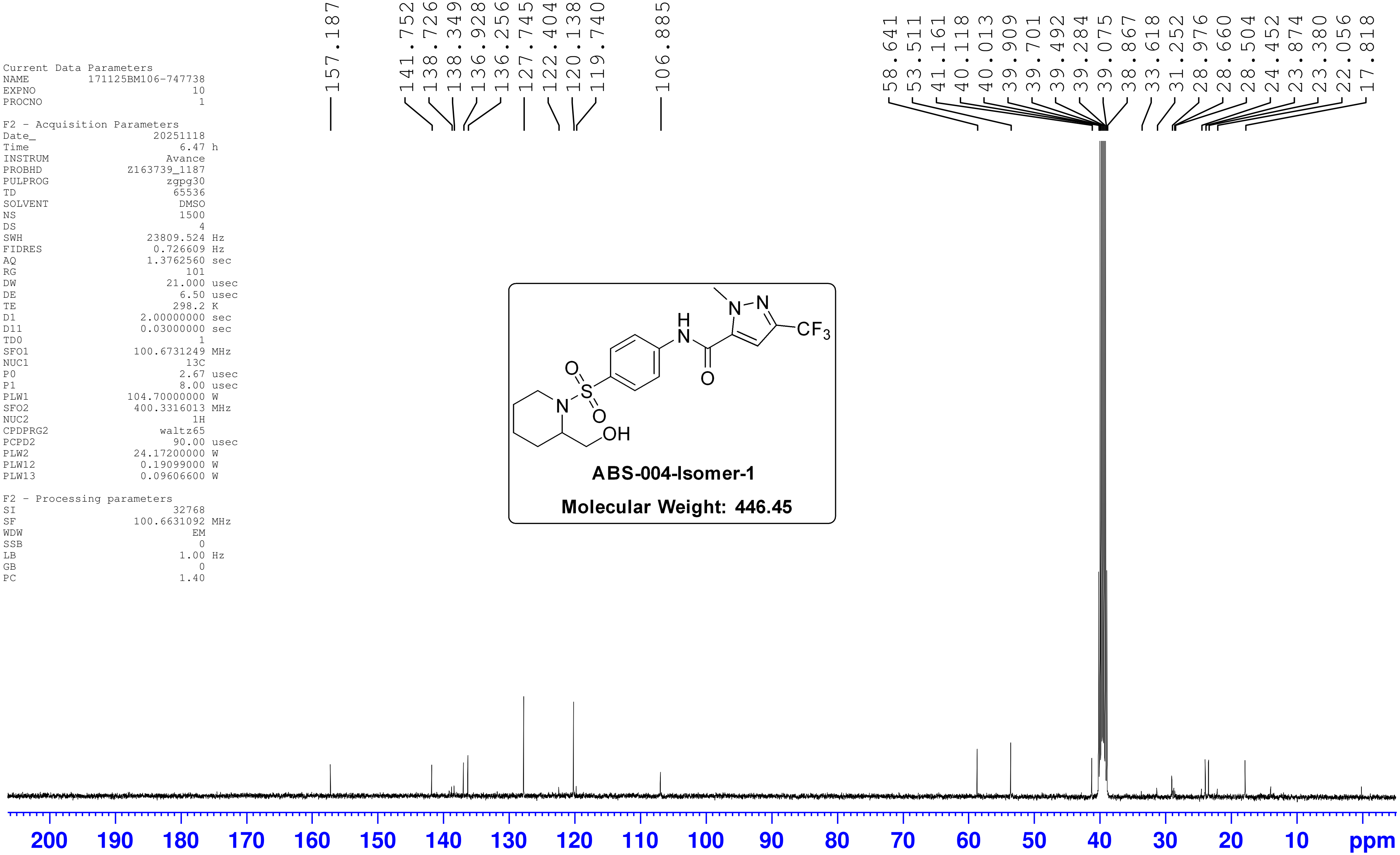

**ABS-004-Isomer-1**

**Molecular Weight: 446.45**

**SAMPLE ID:CCC-853-108710-001-007-ISOMER-1**
**TRF NO:ATMEDU22025-727656**
**Vial No:1:F,2**

**Sai Life Sciences Limited**
**LCMS REPORT**

**Date of Analysis:11-Nov-2025;14:31:39**
**Instrument ID:AMC-LCMS-15**

11112025_045-1A

4: Diode Array
Range: 6.754e+1

| Time | Height | Area | Area% |
| --- | --- | --- | --- |
| 1.29 | 1210738 | 17469.44 | 1.64 |
| 1.61 | 852848 | 11439.22 | 1.08 |
| 1.79 | 67328832 | 1012121.25 | 95.14 |
| 1.99 | 997216 | 12161.41 | 1.14 |
| 2.26 | 81853 | 974.79 | 0.09 |
| 2.37 | 140183 | 1886.99 | 0.18 |
| 2.73 | 545272 | 7793.89 | 0.73 |

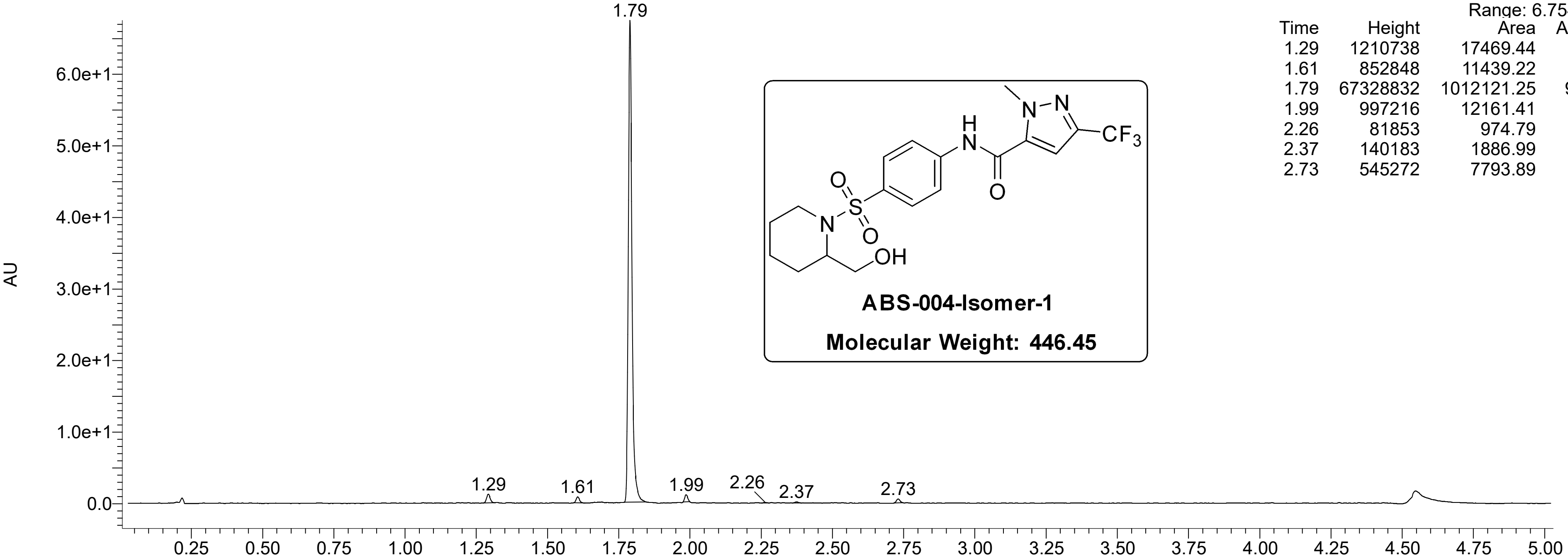

**ABS-004-Isomer-1**

**Molecular Weight: 446.45**

11112025_045-1A

3: Scan ES-
TIC
3.49e7

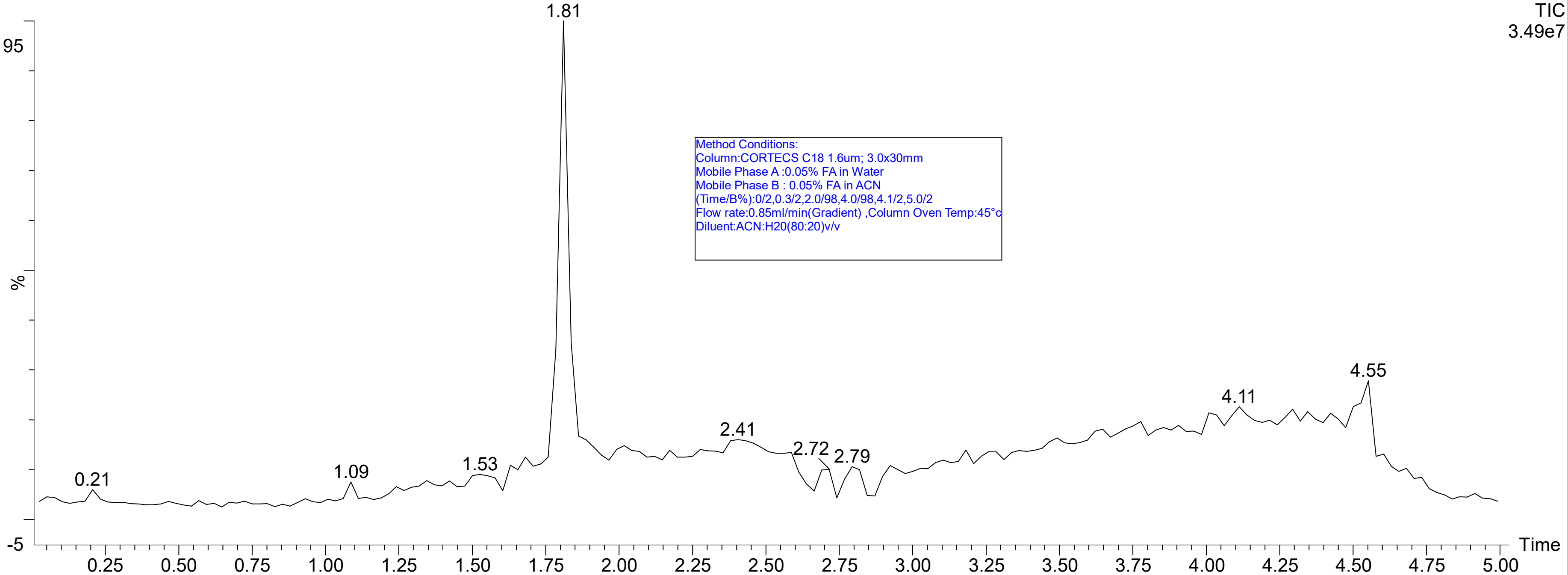

Method Conditions:
Column:CORTECS C18 1.6um; 3.0x30mm
Mobile Phase A :0.05% FA in Water
Mobile Phase B : 0.05% FA in ACN
(Time/B%):0/2,0.3/2,2.0/98,4.0/98,4.1/2,5.0/2
Flow rate:0.85ml/min(Gradient) ,Column Oven Temp:45°c
Diluent:ACN:H20(80:20)v/v

**SAMPLE ID:CCC-853-108710-001-007-ISOMER-1**
**TRF NO:ATMEDU22025-727656**
**Vial No:1:F,2**

**Sai Life Sciences Limited**
**LCMS REPORT**

**Date of Analysis:11-Nov-2025;14:31:39**
**Instrument ID:AMC-LCMS-15**

11112025_045-1A 70 (1.810)

3: Scan ES-
1.68e7

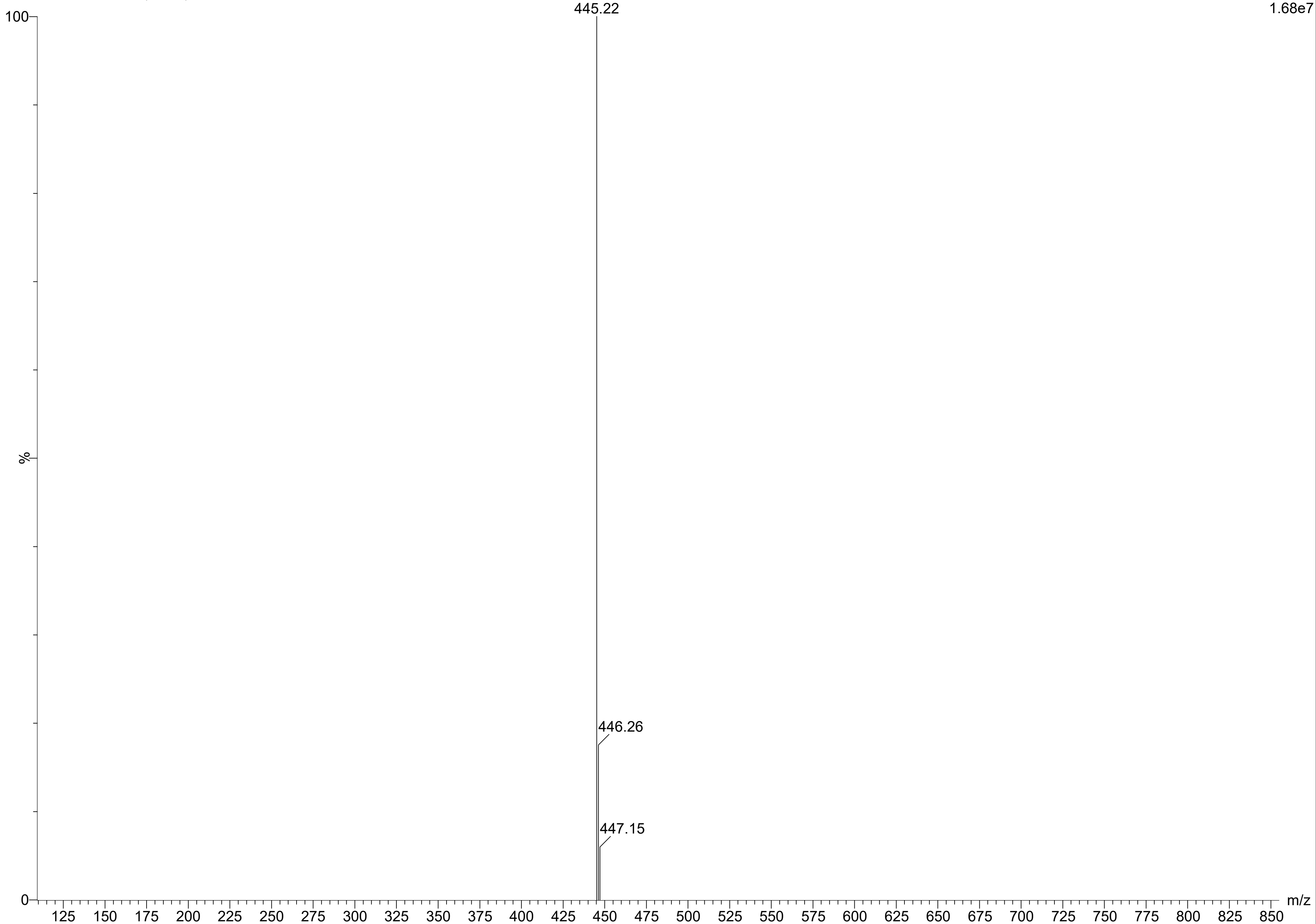

11112025_045-1A 70 (1.810)

3: Scan ES-
1.68e7

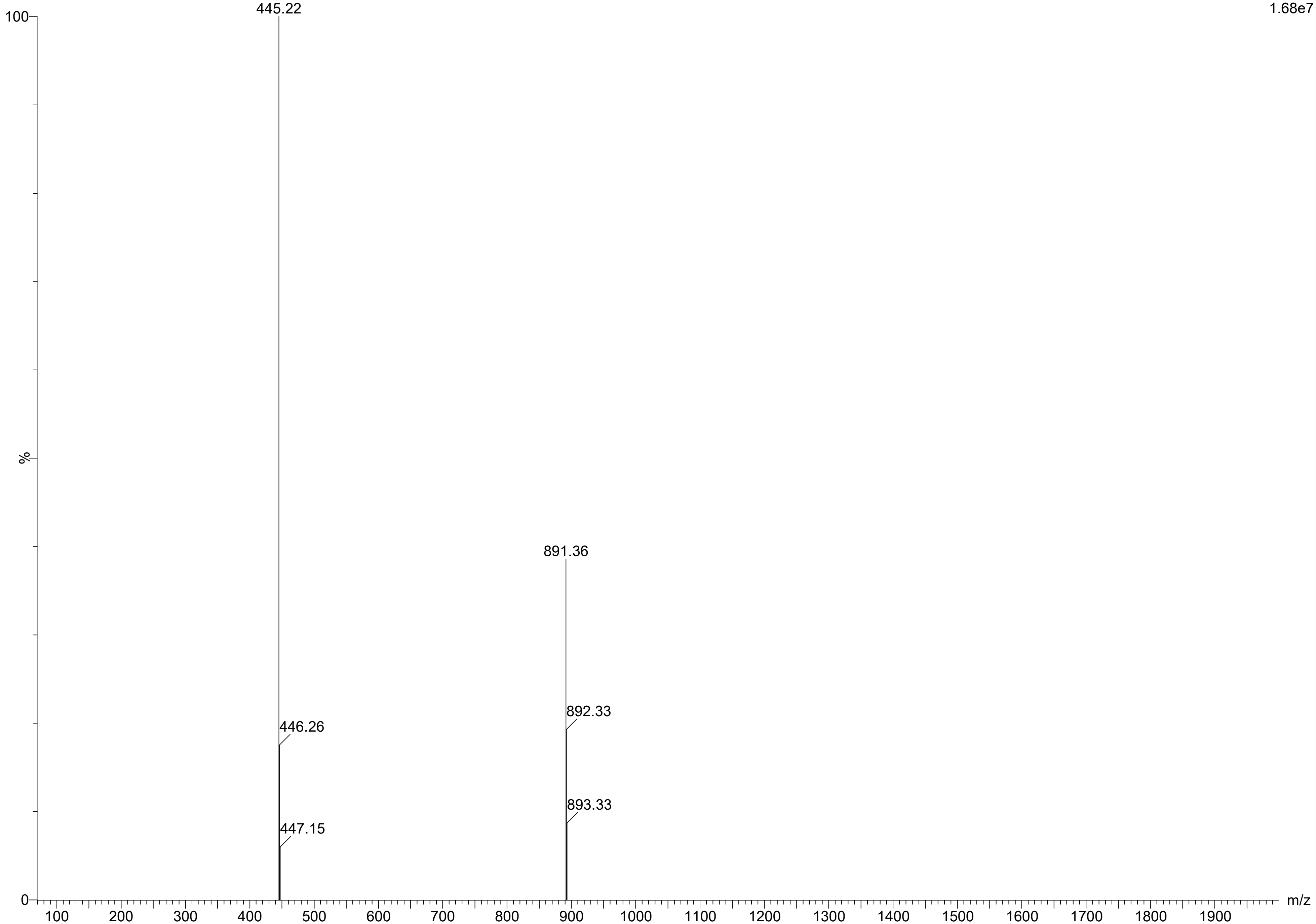

### SAI LIFESCIENCE LTD
### HPLC REPORT

Sai
make it better together

| | |
| --- | --- |
| Sample Name: | CCC-853-108710-001-007-ISOMER-1 |
| Sample Type | ATR |
| Vial: | 1:C,4 |
| Injection #: | 1 |
| Injection Volume: | 1.20 ul |
| Run Time: | 12.0 Minutes |
| TRF No: | ATMEDU22025-727654 |
| Date Acquired: | 11-11-2025 13:52:41 IST |
| Date Processed: | 11-11-2025 14:13:14 IST |

| | |
| --- | --- |
| Acquired By: | MCAnalyst |
| Sample Set Name: | 11_NOV_2025 |
| Acq. Method Set: | YMC_12M_FA_MTH_PDA |
| Processing Method: | 001_SPLT_A |
| Channel Name: | PDA Max Plot 210.0 - 400.0 |
| Proc. Chnl. Descr.: | PDA Spectrum PDA MaxPlot (190.0 |

Column: YMC Triart C-18 1.9um,100 mm X2.1 mm
Mobile Phase A: 0.05% FA in Water
Mobile Phase B: 0.05% FA in Acetonitrile
Colum Temperature: 50°C
Flow Rate:0.5mL/min
Gradient: 0/2,2/2,6/90,9/90,9.1/2,12/2
Diluent:ACN:Water(80:20)V/V
Instrument ID:AMC-UPLC-06

#### Auto-Scaled Chromatogram

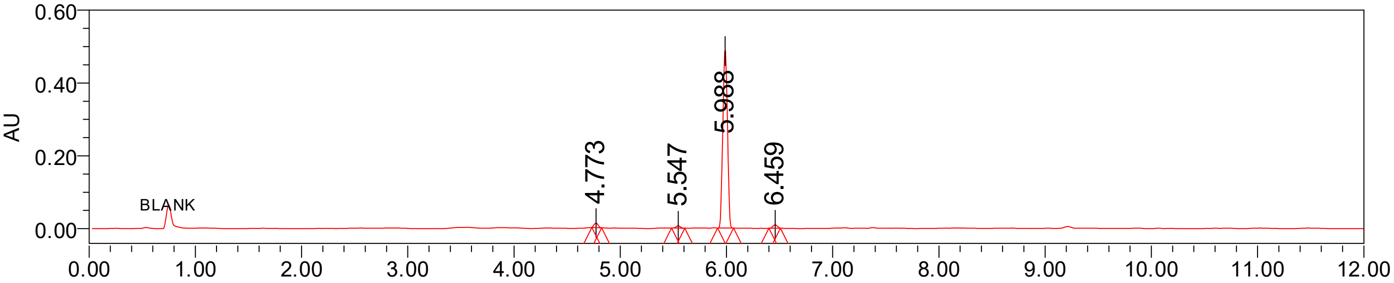

Peak Results

| | Name | RT | Area (µV*sec) | % Area |
| --- | --- | --- | --- | --- |
| 1 | | 4.773 | 32762 | 2.09 |
| 2 | | 5.547 | 17979 | 1.15 |
| 3 | | 5.988 | 1487940 | 95.01 |
| 4 | | 6.459 | 27473 | 1.75 |

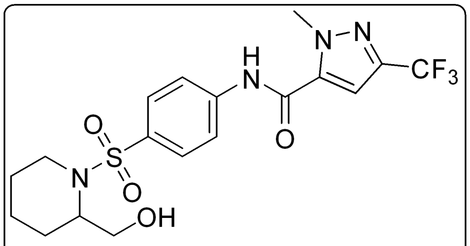

**ABS-004-Isomer-1**

**Molecular Weight: 446.45**

### SAMPLE INFORMATION

| | | | |
|---|---|---|---|
| Sample Name : | CCC-853-108710-001-007-ISOMER-1 | Acquired By: | MCAnalyst |
| | | Sample Set Name: | 12112025_A |
| Vial: | 5 | Acq. Method Set: | chiral_ A_ P1_1ml_MS |
| Injection #: | 1 | Processing Method: | PROCESS 0012 |
| Injection Volume: | 7.00 ul | Channel Name: | 280.0nm |
| Run Time: | 20.0 Minutes | Proc. Chnl. Descr.: | 2998 PDA 280.0 nm (2998 |
| | | | 12-11-2025 12:42:53 IST |
| Date Acquired: | 12-11-2025 11:18:30 IST | | |
| Date Processed: | | | |

| | | | |
|---|---|---|---|
| Sample Name : | CCC-853-108710-001-007-ISOMER-1 | MobilePhase A : | 0.1% FA in HEXANE |
| Tracker ID : | ATMEDU22025-727655 | Mobile Phase B- | DCM:IPA(1:1) |
| Column Name : | CHIRALPAK IC (250*4.6mm,5µ) | | |
| Column ID : | M-ARD-CAL-006 | A B : | 60:40 |
| Flow rate : | 1.00ml/min | System Name : | AMC_HPLC_29 |
| Ref_420771 | | Analyst Name: | YAMINI |

**Auto-Scaled Chromatogram**

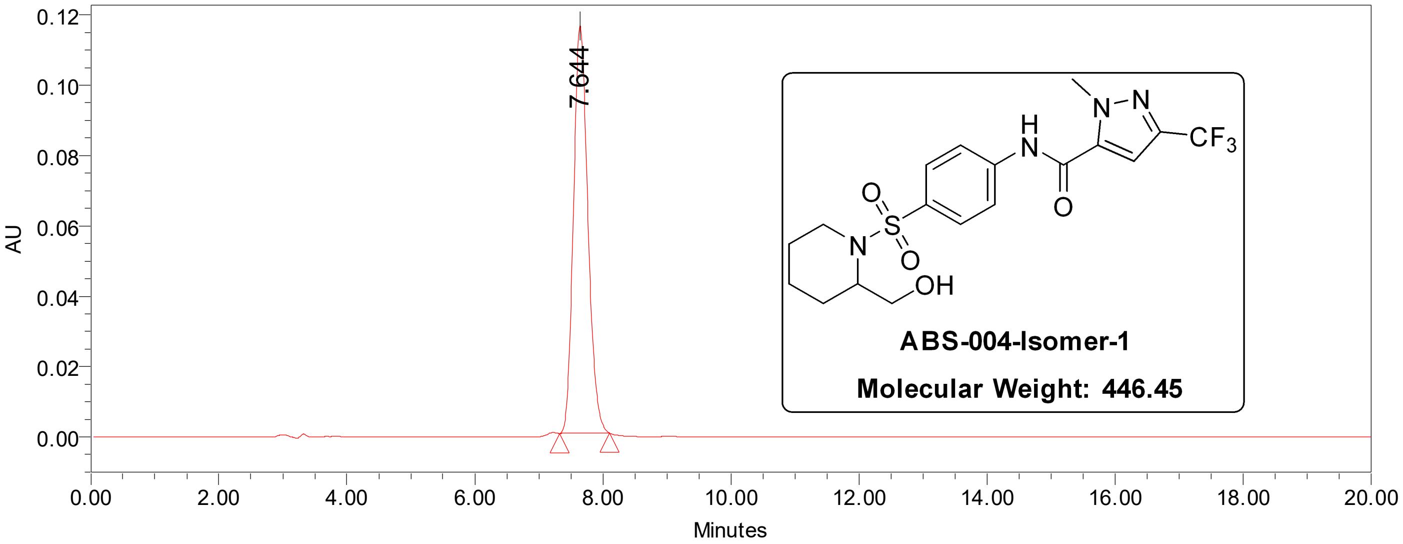

PDA Result Table

| | Name | RT | Area (µV*sec) | % Area | Height (µV) | Width (sec) | Resolution | USP Tailing |
|---|---|---|---|---|---|---|---|---|
| 1 | | 7.644 | 1807892 | 100.00 | 115941 | 46.499 | | |

### Spectrum Index Plot

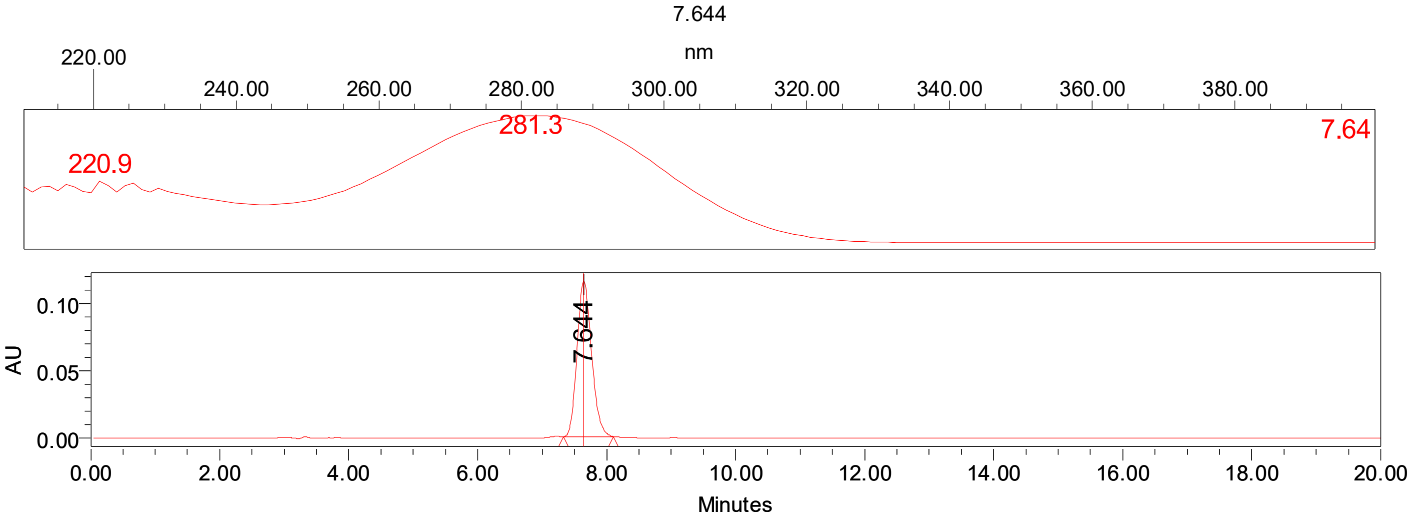

### SAMPLE INFORMATION

Sample Name : CCC-853-108710-001-007-ISOMER-CO
Vial: 4
Injection #: 1
Injection Volume: 7.00 ul
Run Time: 20.0 Minutes

Date Acquired: 12-11-2025 12:22:18 IST
Date Processed:

Acquired By: MCAnalyst
Sample Set Name: 12112025_A
Acq. Method Set: chiral_ A_ P1_1ml_MS
Processing Method: PROCESS 0012
Channel Name: 280.0nm@1
Proc. Chnl. Descr.: 2998 PDA 280.0 nm (2998

12-11-2025 12:43:19 IST

Sample Name : CCC-853-108710-001-007-ISOMER-CO
Tracker ID : ATMEDU22025-727655+727788
Column Name : CHIRALPAK IC (250*4.6mm,5µ)
Column ID : M-ARD-CAL-006
Flow rate : 1.00ml/min
Ref_420771

MobilePhase A : 0.1% FA in HEXANE
Mobile Phase B- DCM:IPA(1:1)
A B : 60:40
System Name : AMC_HPLC_29
Analyst Name: YAMINI

#### Auto-Scaled Chromatogram

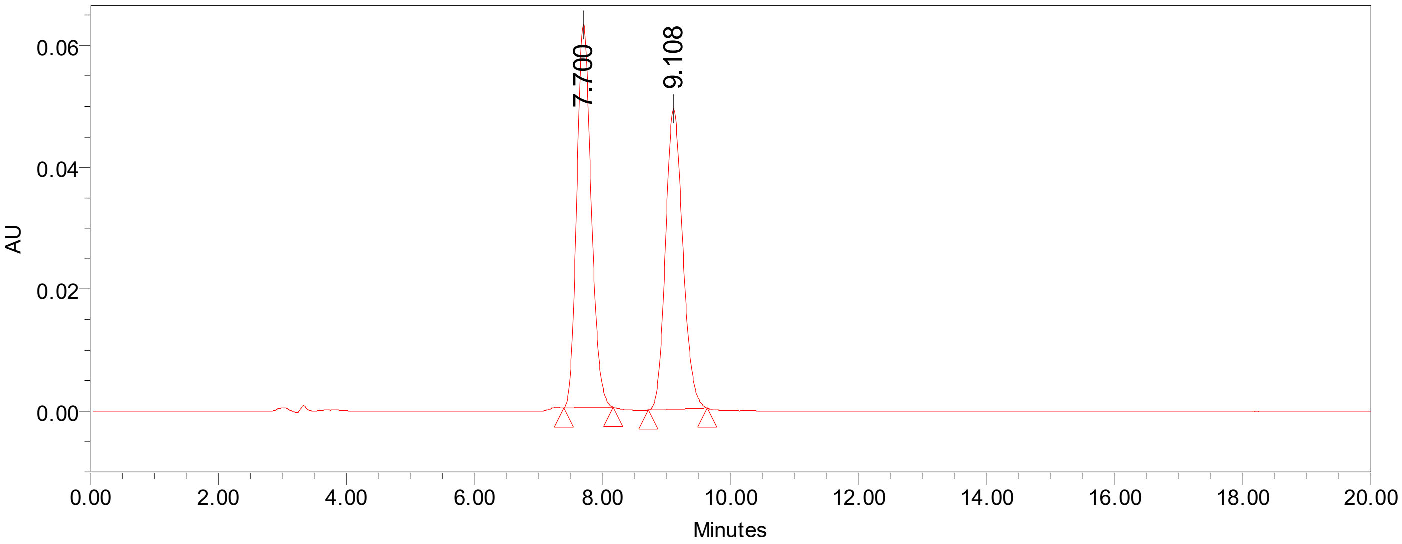

PDA Result Table

| | Name | RT | Area (µV*sec) | % Area | Height (µV) | Width (sec) | Resolution | USP Tailing |
|---|---|---|---|---|---|---|---|---|
| 1 | | 7.700 | 987682 | 51.64 | 62855 | 46.499 | | |
| 2 | | 9.108 | 925091 | 48.36 | 49358 | 54.999 | | |

### Spectrum Index Plot

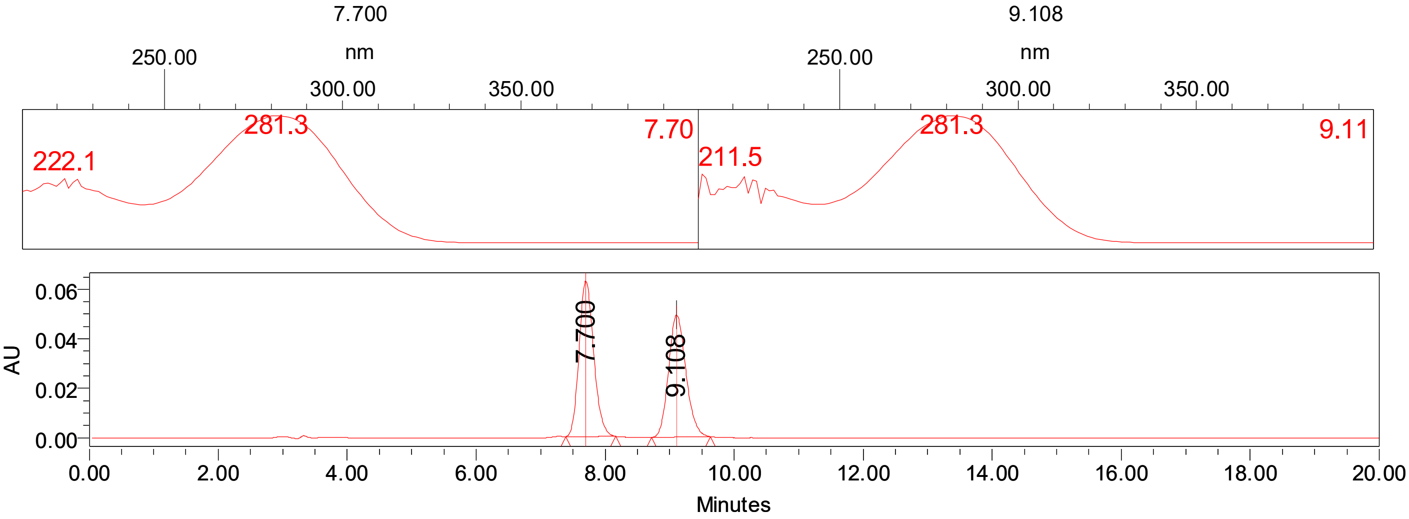

CCC-853108710-001-007-ISOMER-1 #2469 RT: 3.46 AV: 1 SM: 11G NL: 1.61E7
T: FTMS + p ESI Full ms [300.0000-3000.0000]

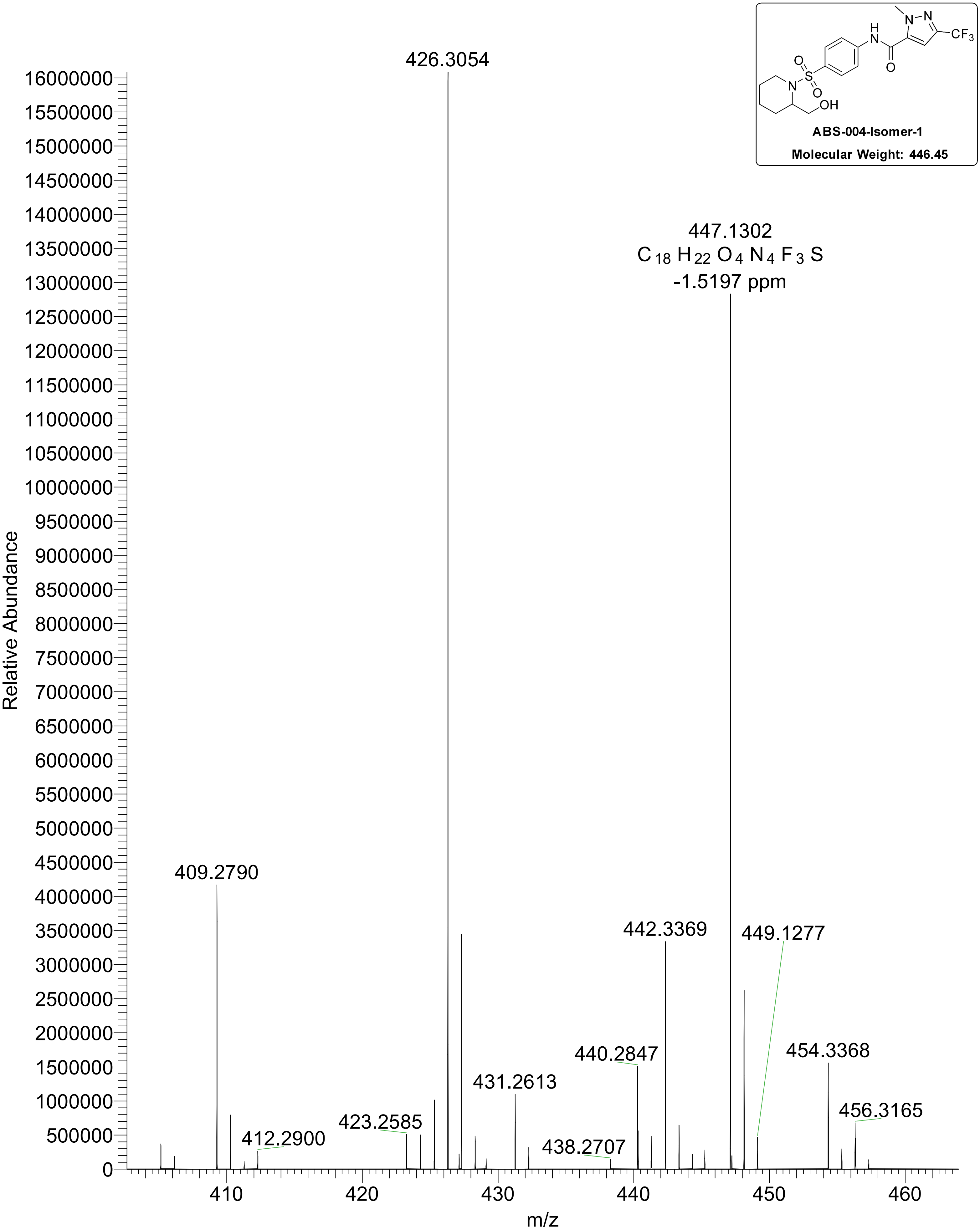

105604-001-012{ATMEDU22023-346510}
1H DMSO-D6
06-09-2023(012)

Sai
Make it better together

**Current Data Parameters**

| | |
|---|---|
| NAME | 346510 |
| EXPNO | 1 |
| PROCNO | 1 |

**F2 - Acquisition Parameters**

| | | |
|---|---|---|
| Date_ | 20230906 | |
| Time | 11.27 | h |
| INSTRUM | Avance Neo Nanobay 400MHz | |
| PROBHD | Z163739_0392 ( | |
| PULPROG | zg30 | |
| TD | 65536 | |
| SOLVENT | DMSO | |
| NS | 16 | |
| DS | 0 | |
| SWH | 8620.689 | Hz |
| FIDRES | 0.263083 | Hz |
| AQ | 3.8010881 | sec |
| RG | 101 | |
| DW | 58.000 | usec |
| DE | 13.14 | usec |
| TE | 300.9 | K |
| D1 | 1.00000000 | sec |
| TD0 | 1 | |
| SFO1 | 400.3024719 | MHz |
| NUC1 | 1H | |
| P0 | 2.67 | usec |
| P1 | 8.00 | usec |
| PLW1 | 23.41300011 | W |

**F2 - Processing parameters**

| | | |
|---|---|---|
| SI | 65536 | |
| SF | 400.3000025 | MHz |
| WDW | EM | |
| SSB | 0 | |
| LB | 0.30 | Hz |
| GB | 0 | |
| PC | 1.00 | |

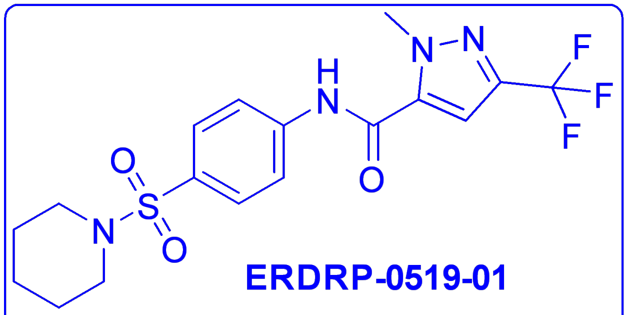

**ERDRP-0519-01**

Chemical Formula: $C_{17}H_{19}F_3N_4O_3S$
Exact Mass: 416.11

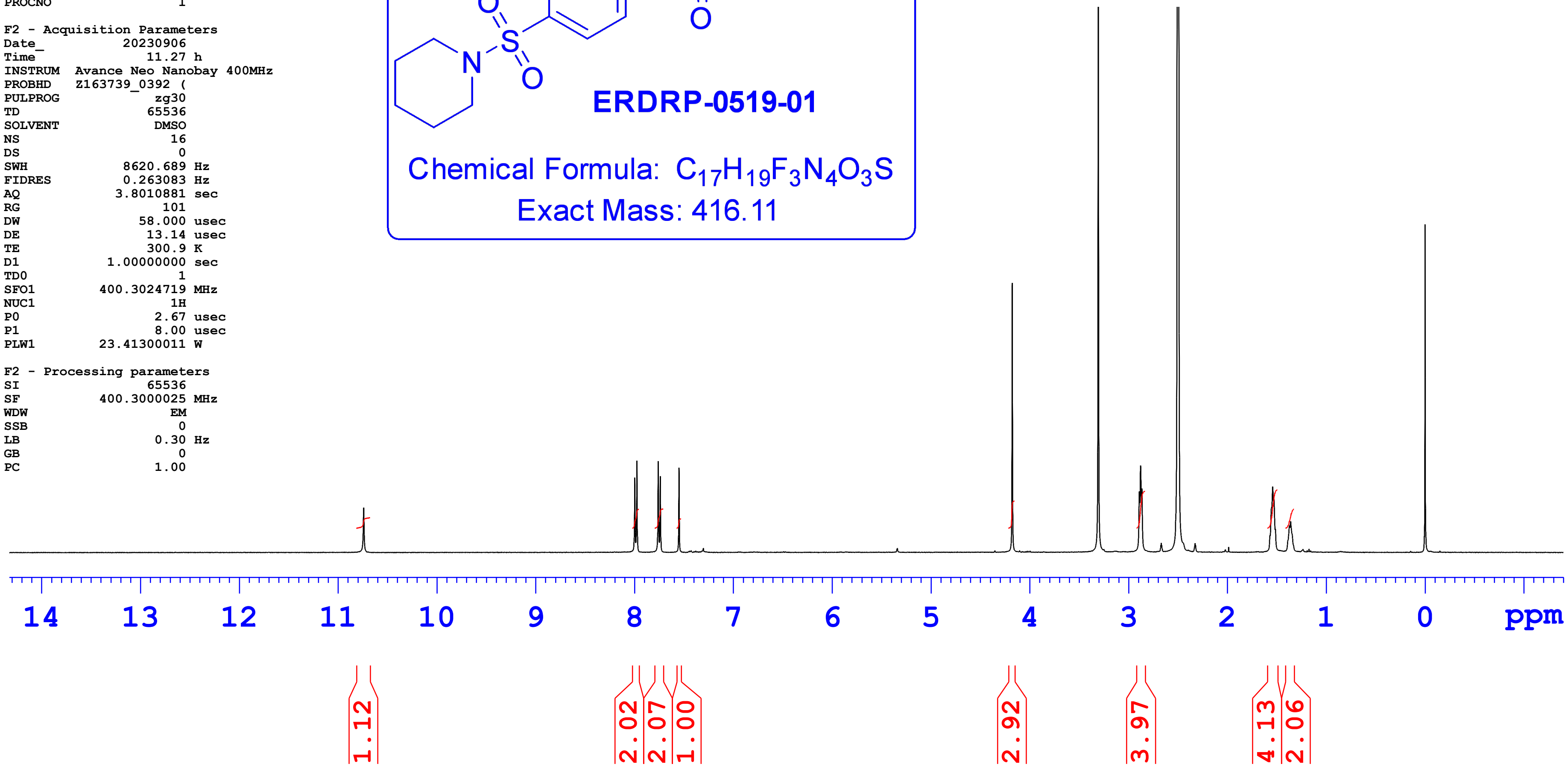

105604-001-012{ATMEDU22025-648570} IN DMSO-d6
C13
FILE NO: 171025BM097-648570
BRUKER 400MHZ
AMC-NMR-09

Sai
Make it better together

Current Data Parameters

| | |
|---|---|
| NAME | 171025BM097-648570 |
| EXPNO | 13 |
| PROCNO | 1 |

F2 - Acquisition Parameters

| | |
|---|---|
| Date_ | 20251019 |
| Time | 9.50 |
| INSTRUM | Avance |
| PROBHD | Z163739_1187 |
| PULPROG | zgpg30 |
| TD | 65536 |
| SOLVENT | DMSO |
| NS | 5000 |
| DS | 4 |
| SWH | 23809.524 |
| FIDRES | 0.726609 |
| AQ | 1.3762560 |
| RG | 101 |
| DW | 0.000 |
| DE | 6.50 |
| TE | 298.1 |
| D1 | 2.00000000 |
| D11 | 0.03000000 |
| TD0 | 1 |
| SFO1 | 100.6731249 |
| NUC1 | 13C |
| P0 | 2.67 |
| P1 | 8.00 |
| PLW1 | 104.70000000 |
| SFO2 | 400.3316013 |
| NUC2 | 1H |
| CPDPRG2 | waltz65 |
| PCPD2 | 90.00 |
| PLW2 | 24.17200000 |
| PLW12 | 0.19099000 |
| PLW13 | 0.09606600 |

F2 - Processing parameters

| | | |
|---|---|---|
| SI | 32768 | |
| SF | 100.6631083 | MHz |
| WDW | EM | |
| SSB | 0 | |
| LB | 2.00 | Hz |
| GB | 0 | |
| PC | 1.40 | |

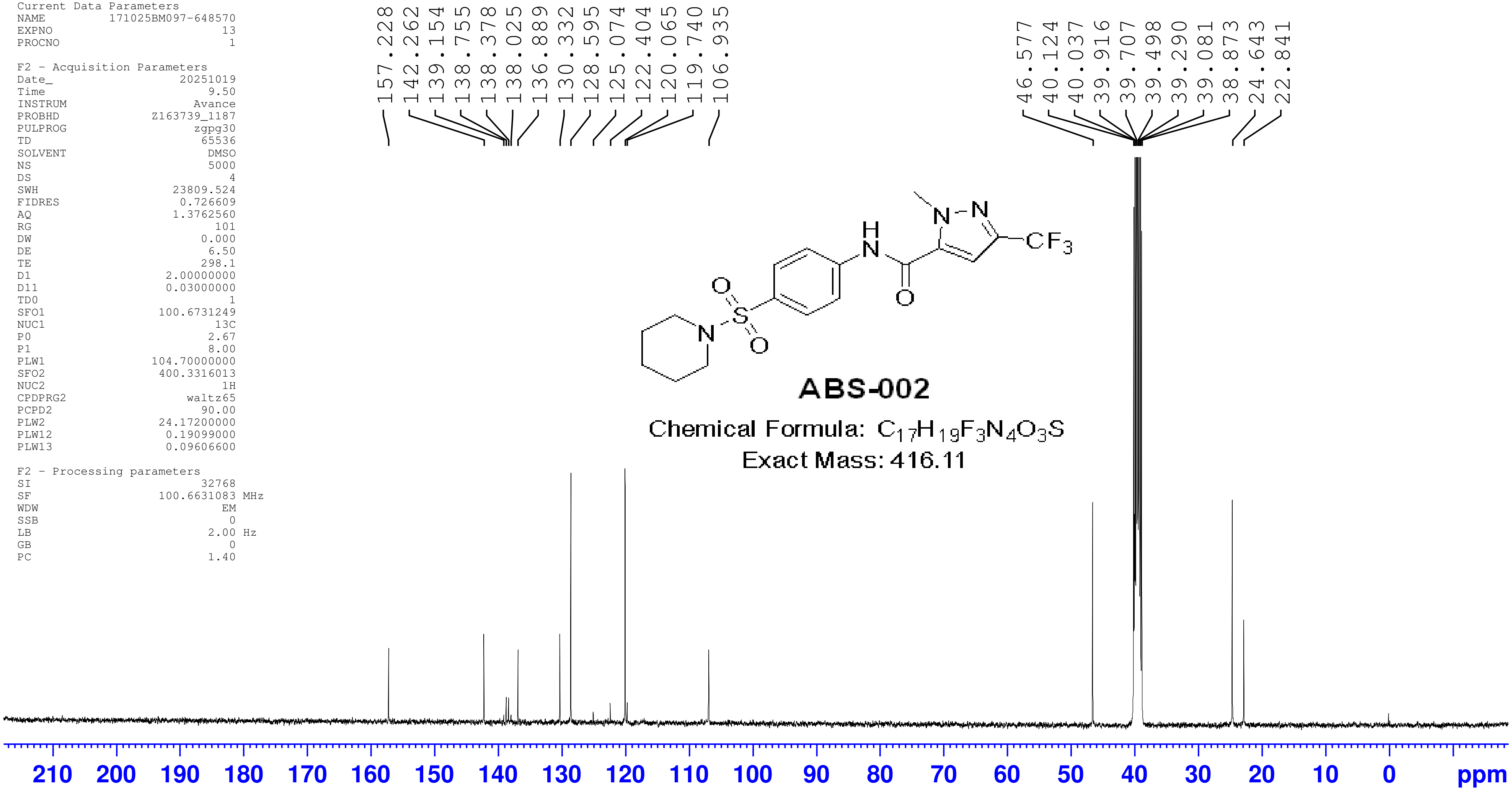

**ABS-002**

Chemical Formula: $C_{17}H_{19}F_3N_4O_3S$
Exact Mass: 416.11

### LCMS Report

Sai
make it better together

#### Sample Information

Acquired By :System Administrator
Instrument ID : AMC-LCMS-13
Date Acquired : 9/5/2023 9:35:52 PM
Sample ID : 105604-001-012
AR Number :ATMEDU22023-346509
Method Filename : Formic Acid_3.7 ROUTINE_1.0mL.lcm

Method Details:
Column: X-Select CSH C18, (50mm*3.0mm,2.5µ)
Mobile Phase A: 0.05% Formic Acid in Water
Mobile Phase B: 0.05% Formic Acid in Acetonitrile
Flow rate: 1.0mL/min.
Column temperature: 40°C
Gradient Program (B%) :0.0/2, 0.3/2,2.0/98, 2.8/98, 3.0/2,3.7/2.

D:\AMC-LCMS-13\2023\data\SEP\05\111.lcd

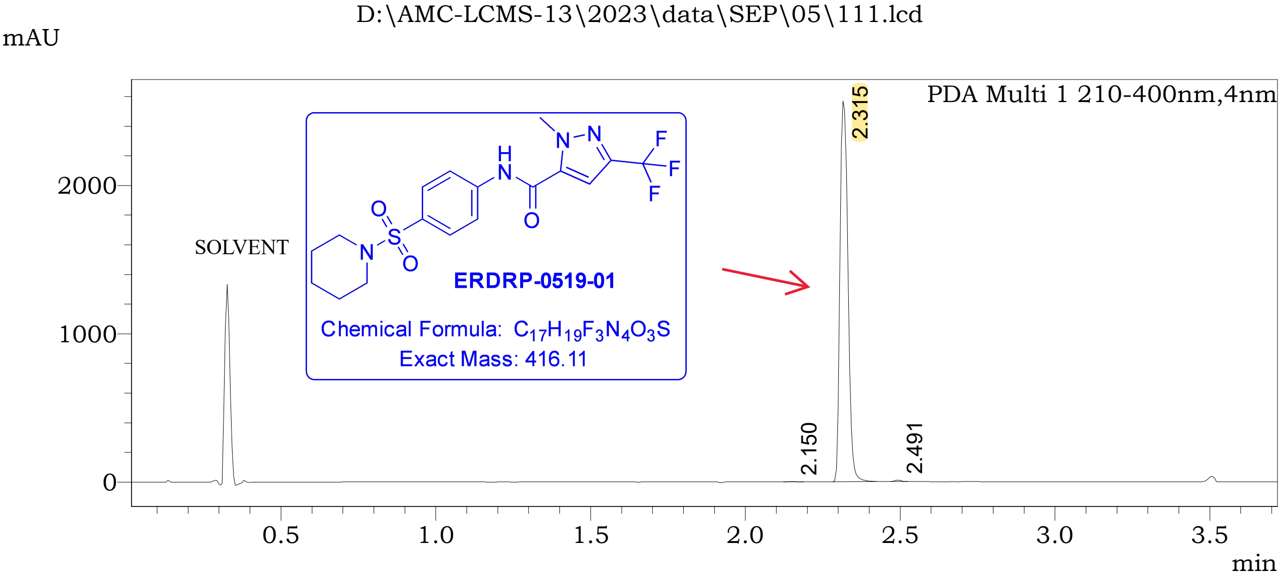

MS Chromatogram

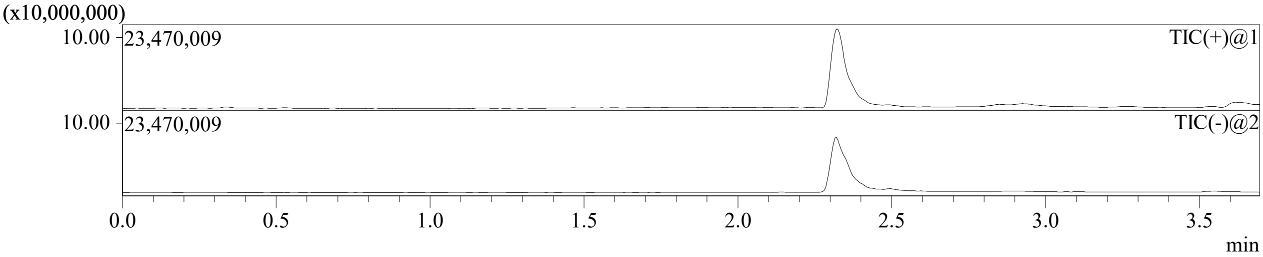

MS Spectrum
Ret. Time: 2.340 Base Peak: 416.9(9633653) Polarity: Positive segment: 1 Event: 1

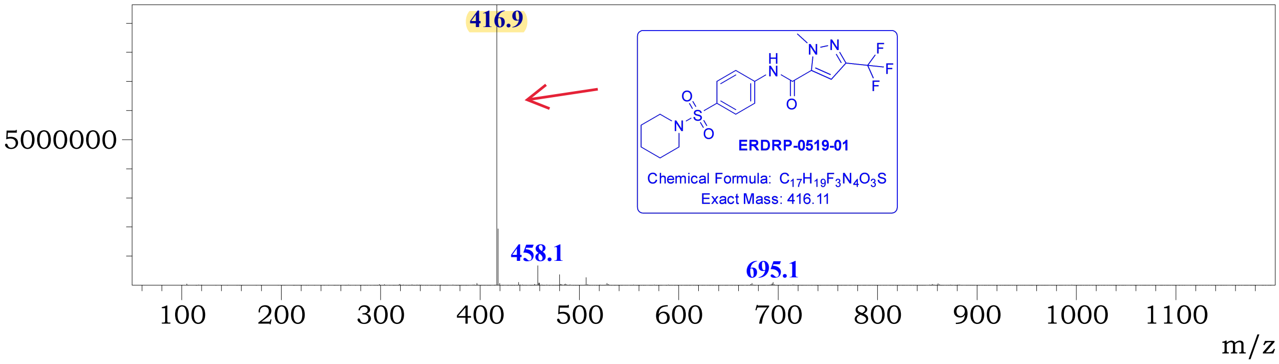

Ret. Time: 2.342 Base Peak: 415.1(8204363) Polarity: Negative segment: 1 Event: 2

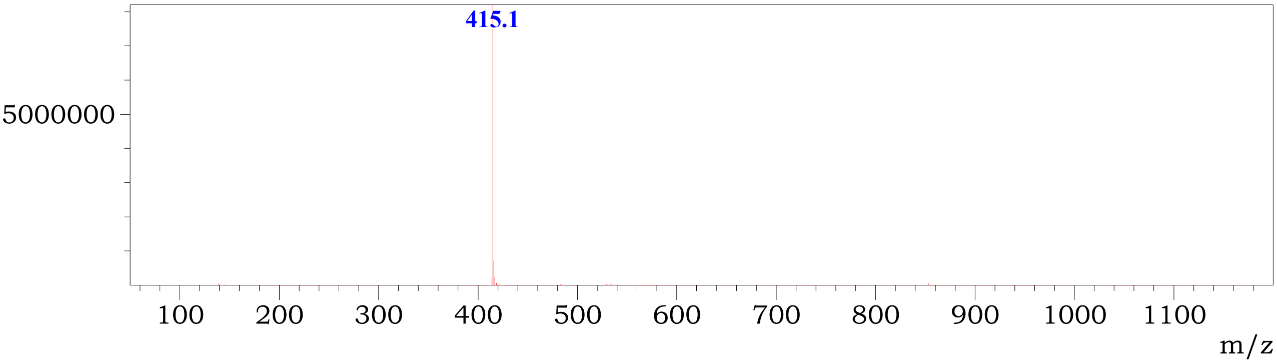

Peak Table

PDA Ch1 210-400nm

| Peak# | Ret. Time | Area | Area% |
| --- | --- | --- | --- |
| 1 | 2.15 | 2493 | 0.06 |
| 2 | 2.32 | 4607161 | 99.63 |
| 3 | 2.50 | 14871 | 0.33 |
| Total | | 4624524 | 100.00 |

### HPLC REPORT

#### Sample Information

| | |
|---|---|
| Acquired by | : Admin |
| Date Acquired | : 09/05/2023 21:41:49 |
| Sample Name | : ATR |
| Sample ID | : 105604-001-012 |
| Data File | : 002.lcd |
| Method File | :X BRIDGE-ABC-18MIN_DEG.lcm |
| AR number | :ATMEDU22023-346508 |

Method:- BASIC Routine 18 min
Column : X-Bridge C18 (4.6*150) mm 5u
Mobile Phase: A - 5 mM Ammonium bicarbonate in water
B - Acetonitrile
Inj Volume; 5.0µL,
Flow Rate: 1.0 mL/minute
Gradient program: Time(min)/ B Conc. :

| | | | |
|---|---|---|---|
| 0.01 | Pumps | Pump B Conc. | 5 |
| 1.00 | Pumps | Pump B Conc. | 5 |
| 8.00 | Pumps | Pump B Conc. | 100 |
| 12.00 | Pumps | Pump B Conc. | 100 |
| 14.10 | Pumps | Pump B Conc. | 5 |
| 18.00 | Pumps | Pump B Conc. | 5 |
| 18.00 | Controller | Stop | |

#### Chromatogram

ATR D:\HPLC-13\DATA2\2023\SEP\06\SAMPLE\002.lcd

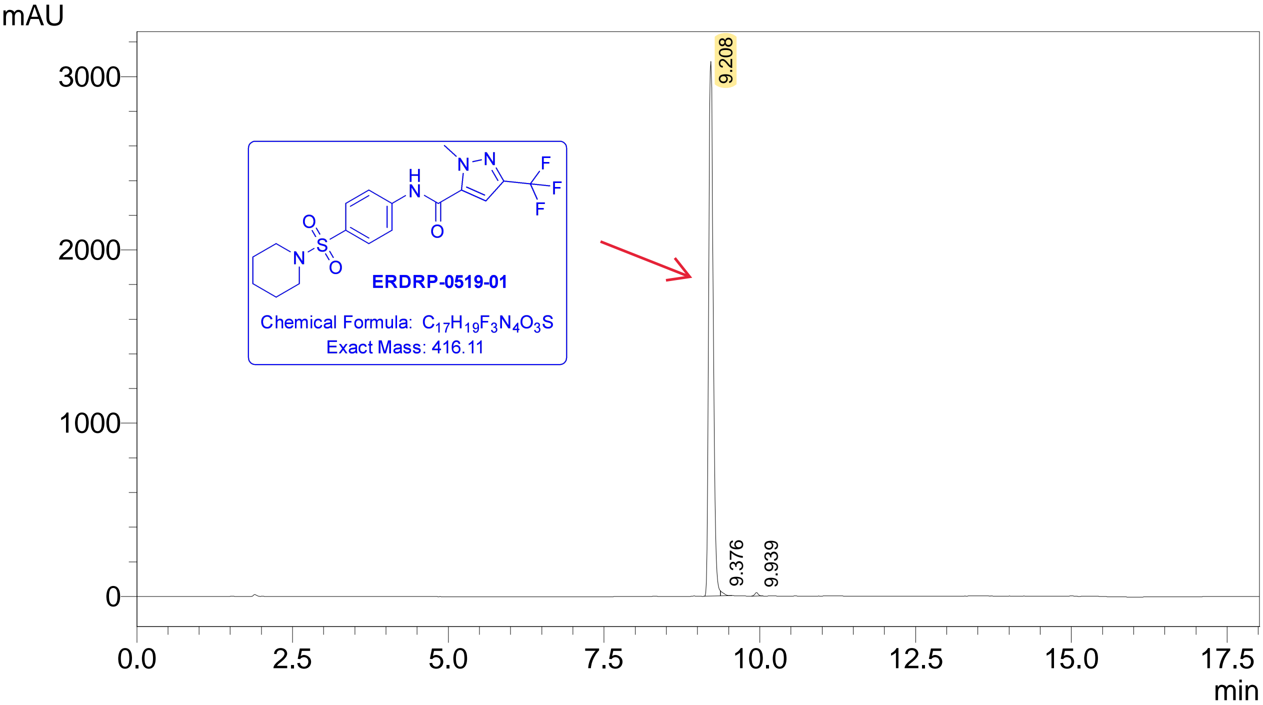

1 PDA Multi 1 / 210nm - 400nm 4nm

#### PeakTable

PDA Ch1 210nm - 400nm 4nm

| Peak# | Ret. Time | Area | Area % | Peak Purity Index |
|---|---|---|---|---|
| 1 | 9.208 | 15335649 | 98.938 | 0.99895 |
| 2 | 9.376 | 88738 | 0.572 | 0.97449 |
| 3 | 9.939 | 75828 | 0.489 | 0.99998 |
| Total | | 15500215 | 100.000 | |

105604-001-012 #834-853 RT: 1.45-1.48 AV: 5 NL: 5.00E7
T: FTMS + c ESI Full ms [100.0000-800.0000]

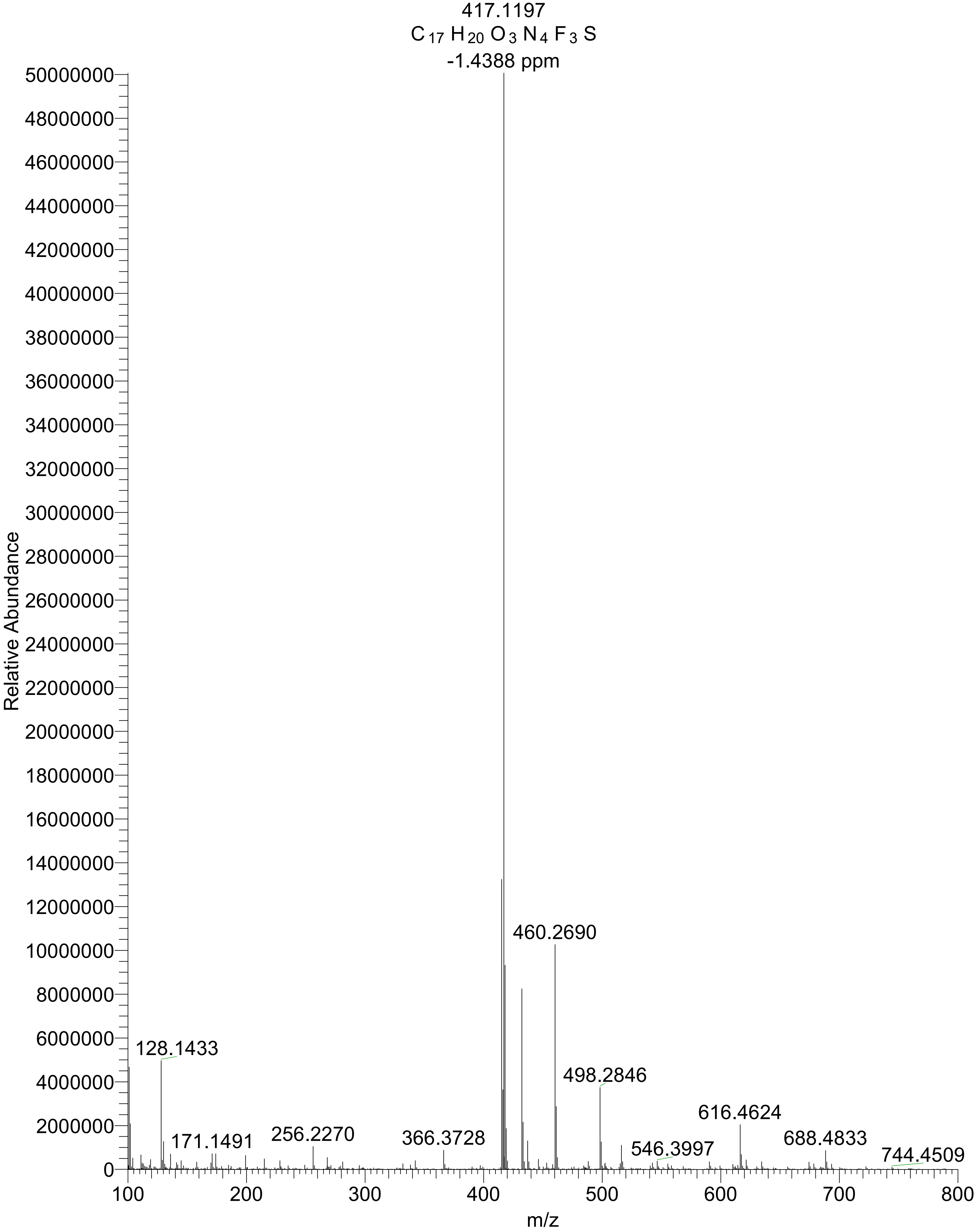

105604-001-012 #834-853 RT: 1.45-1.48 AV: 5 NL: 5.00E7
T: FTMS + c ESI Full ms [100.0000-800.0000]

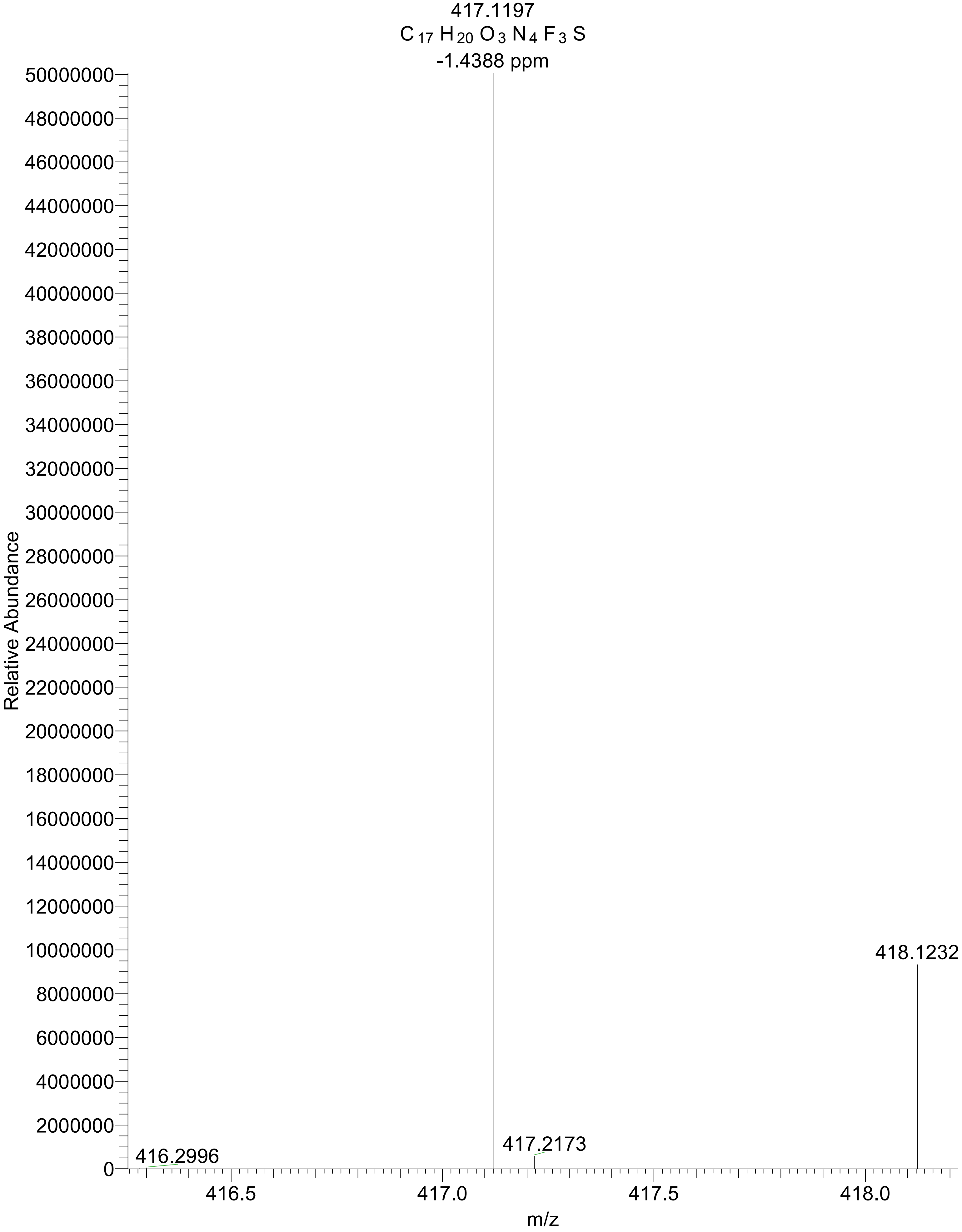

CCC-584-104829-001-064-Pk-2{ATMEDU22023-606072}    IN DMSO-D6
FILE NO. BNM02291223BM133
BRUKER 400 MHz

Sai
Make it better together

**Current Data Parameters**

| | |
|---|---|
| NAME | BNM02291223BM133 |
| EXPNO | 1 |
| PROCNO | 1 |

**F2 - Acquisition Parameters**

| | | |
|---|---|---|
| Date_ | 20231230 | |
| Time | 0.32 | h |
| INSTRUM | Avance Neo | |
| PROBHD | Z163739_0172 ( | |
| PULPROG | zg30 | |
| TD | 32668 | |
| SOLVENT | DMSO | |
| NS | 48 | |
| DS | 2 | |
| SWH | 8196.722 | Hz |
| FIDRES | 0.501820 | Hz |
| AQ | 1.9927480 | sec |
| RG | 101 | |
| DW | 61.000 | usec |
| DE | 13.89 | usec |
| TE | 300.2 | K |
| D1 | 2.00000000 | sec |
| TD0 | 1 | |
| SFO1 | 400.3024719 | MHz |
| NUC1 | 1H | |
| P0 | 2.67 | usec |
| P1 | 8.00 | usec |
| PLW1 | 22.38100052 | W |

**F2 - Processing parameters**

| | | |
|---|---|---|
| SI | 65536 | |
| SF | 400.3000025 | MHz |
| WDW | EM | |
| SSB | 0 | |
| LB | 0.30 | Hz |
| GB | 0 | |
| PC | 1.00 | |

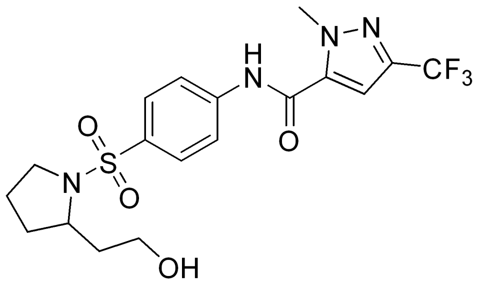

Exact Mass: 446.12

**ABS-058-Isomer-2**

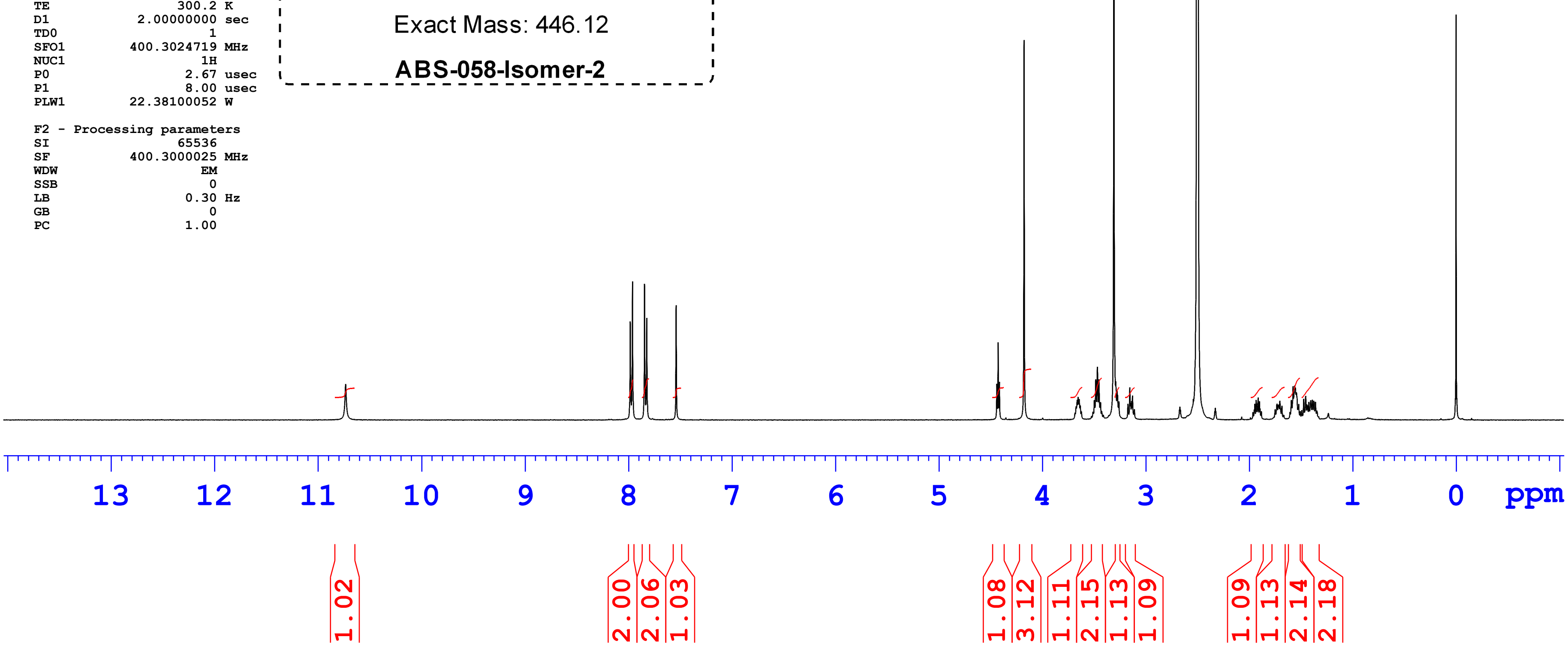

CCC-584-104829-001-064-Pk-2{ATMEDU22025-654233} IN DMSO-d6
C13 EXPT
FILE NO: 171025BM096-654233
BRUKER 400MHZ
AMC-NMR-09

Sai Make it better together

Current Data Parameters

| | |
|---|---|
| NAME | 171025BM096-654233 |
| EXPNO | 13 |
| PROCNO | 1 |

F2 - Acquisition Parameters

| | |
|---|---|
| Date_ | 20251019 |
| Time | 4.02 |
| INSTRUM | Avance |
| PROBHD | Z163739_1187 |
| PULPROG | zgpg30 |
| TD | 65536 |
| SOLVENT | DMSO |
| NS | 5000 |
| DS | 4 |
| SWH | 23809.524 |
| FIDRES | 0.726609 |
| AQ | 1.3762560 |
| RG | 101 |
| DW | 0.000 |
| DE | 6.50 |
| TE | 298.2 |
| D1 | 2.00000000 |
| D11 | 0.03000000 |
| TD0 | 1 |
| SFO1 | 100.6731249 |
| NUC1 | 13C |
| P0 | 2.67 |
| P1 | 8.00 |
| PLW1 | 104.70000000 |
| SFO2 | 400.3316013 |
| NUC2 | 1H |
| CPDPRG2 | waltz65 |
| PCPD2 | 90.00 |
| PLW2 | 24.17200000 |
| PLW12 | 0.19099000 |
| PLW13 | 0.09606600 |

F2 - Processing parameters

| | | |
|---|---|---|
| SI | 32768 | |
| SF | 100.6631091 | MHz |
| WDW | EM | |
| SSB | 0 | |
| LB | 2.00 | Hz |
| GB | 0 | |
| PC | 1.40 | |

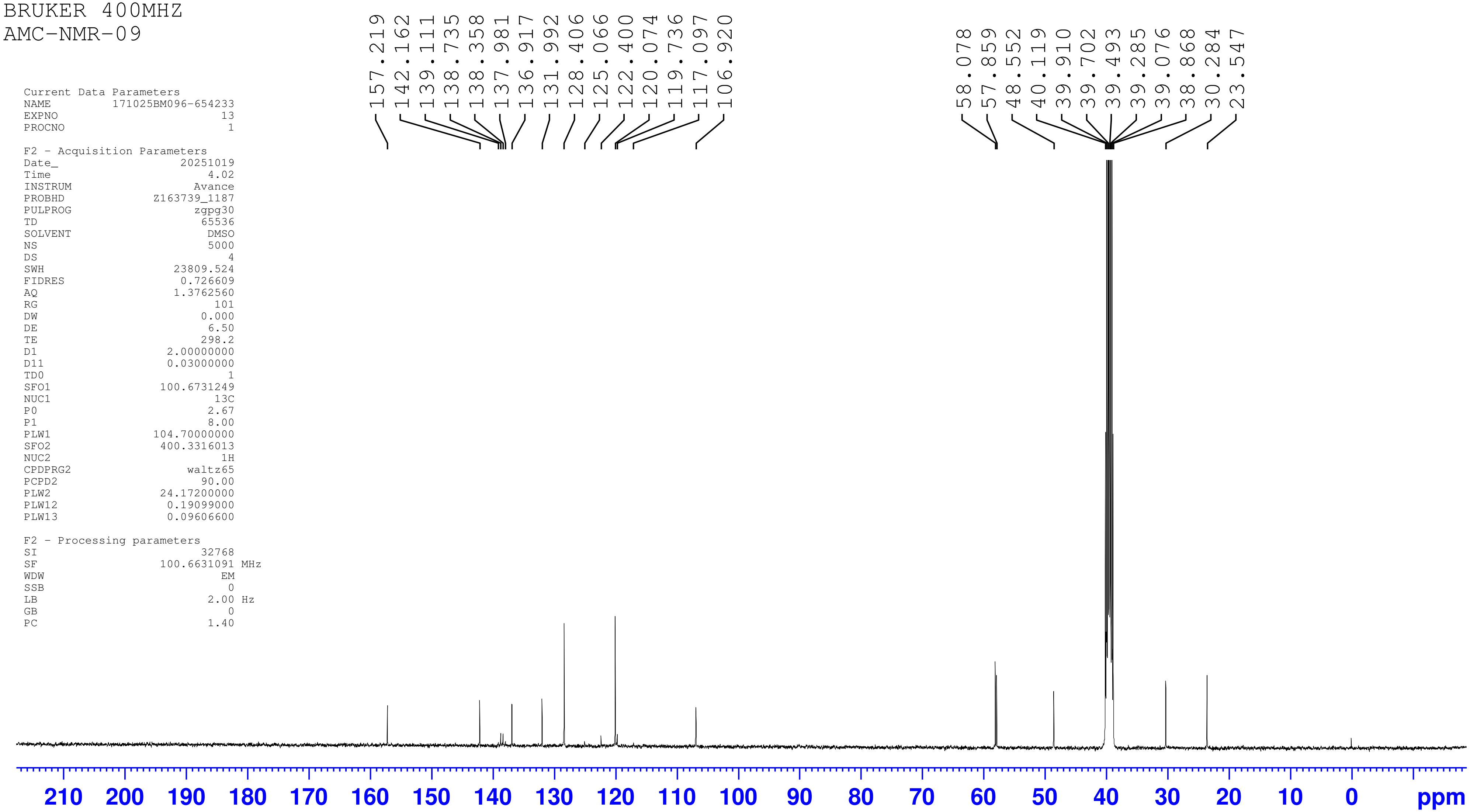

27122023_135A

3: Diode Array
Range: 1.628e+2

| Time | Height | Area | Area% |
| --- | --- | --- | --- |
| 1.93 | 171225 | 2117.66 | 0.08 |
| 2.09 | 162673872 | 2593445.00 | 99.92 |

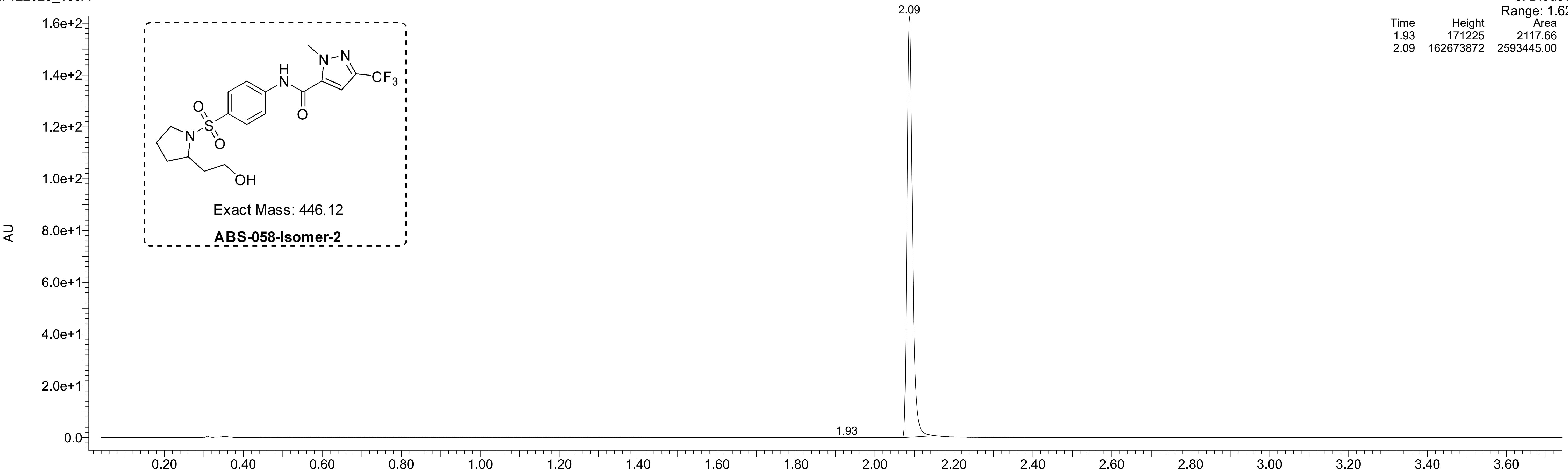

Exact Mass: 446.12

**ABS-058-Isomer-2**

27122023_135A

1: Scan ES+
TIC
2.28e8

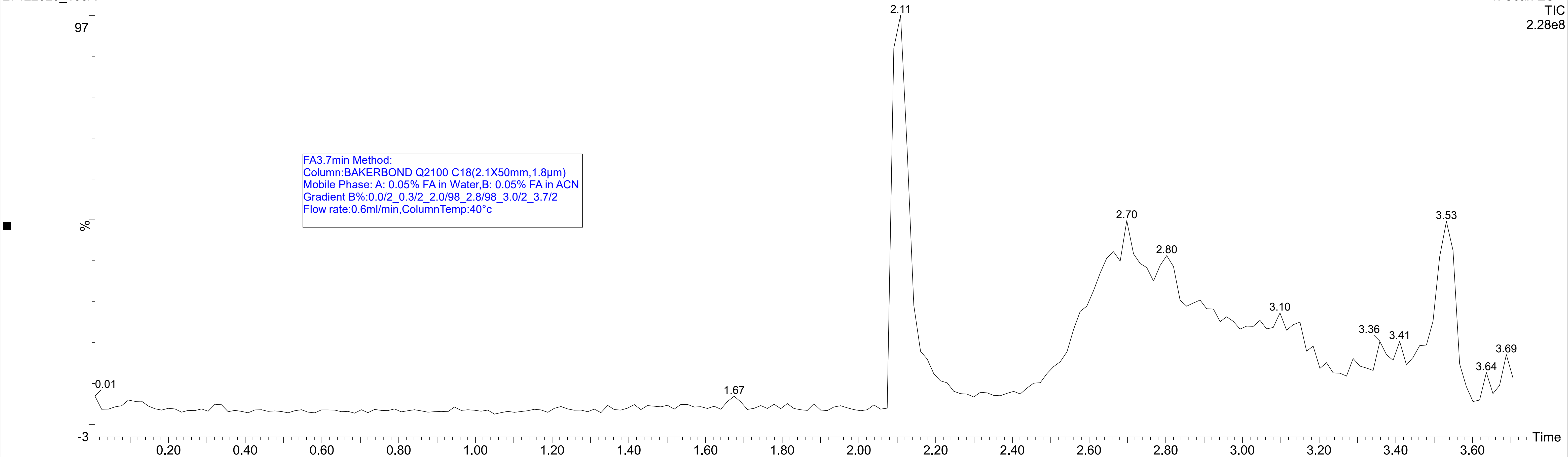

FA3.7min Method:
Column:BAKERBOND Q2100 C18(2.1X50mm,1.8µm)
Mobile Phase: A: 0.05% FA in Water,B: 0.05% FA in ACN
Gradient B%:0.0/2_0.3/2_2.0/98_2.8/98_3.0/2_3.7/2
Flow rate:0.6ml/min,ColumnTemp:40°c

**SAMPLE ID:CCC-584-104829-001-064-Pk-2**
**TRF NO:ATMEDU22023-599843**
**Vial NO:1:E,6**

**Sai Life Sciences Limited**
**LCMS REPORT**

**Date of Analysis:27-Dec-2023;22:31:31**
**Instrument ID:AMC-LCMS-16**

27122023_135A 122 (2.108)

1: Scan ES+
1.17e8

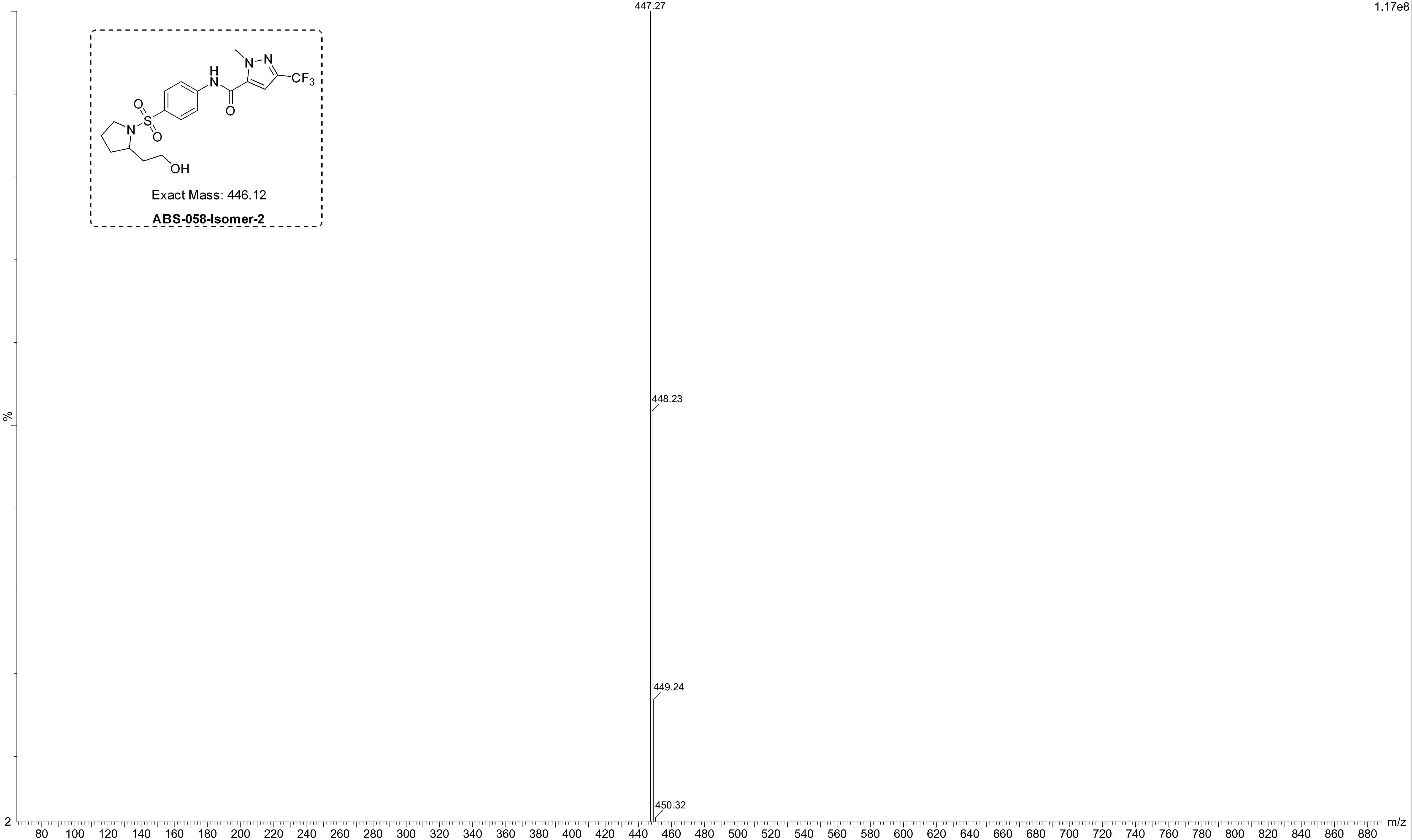

### SAILIFE SCIENCE LTD
### HPLC REPORT

| | | | |
|---|---|---|---|
| Sample Name: | CCC-584-104829-001-064-Pk-2 | Acquired By: | MCAnalyst |
| Sample Type: | ATR | Sample Set Name: | 27DEC2023 |
| Vial: | 1:E,2 | Acq. Method Set: | BAKERBOND_11M_TFA_MTH |
| Injection #: | 1 | Processing Method: | 002 |
| Injection Volume: | 1.50 ul | Channel Name: | PDA Max Plot 210.0 - 400.0 |
| Run Time: | 11.0 Minutes | Proc. Chnl. Descr.: | PDA Spectrum PDA MaxPlot (190.0 |
| TRF No: | ATMEDU22023-599842 | | |
| Date Acquired: | 27-12-2023 22:34:08 IST | | |
| Date Processed: | 28-12-2023 07:38:56 IST | | |

Column: BAKERBOND 1.8um C18,100 mm X 2.1 mm
Mobile Phase A: 0.05% TFA in Water
Mobile Phase B: 0.05% TFA in Acetonitrile
Colum Temperature: 50°C
Flow Rate: 0.5 mL/ min
Gradient: 0/5, 1/5, 6/90, 8.5/90, 8.8/5, 11/5
Diluent: ACN : Water
Instrument ID: AMC-UPLC-05

**Auto-Scaled Chromatogram**

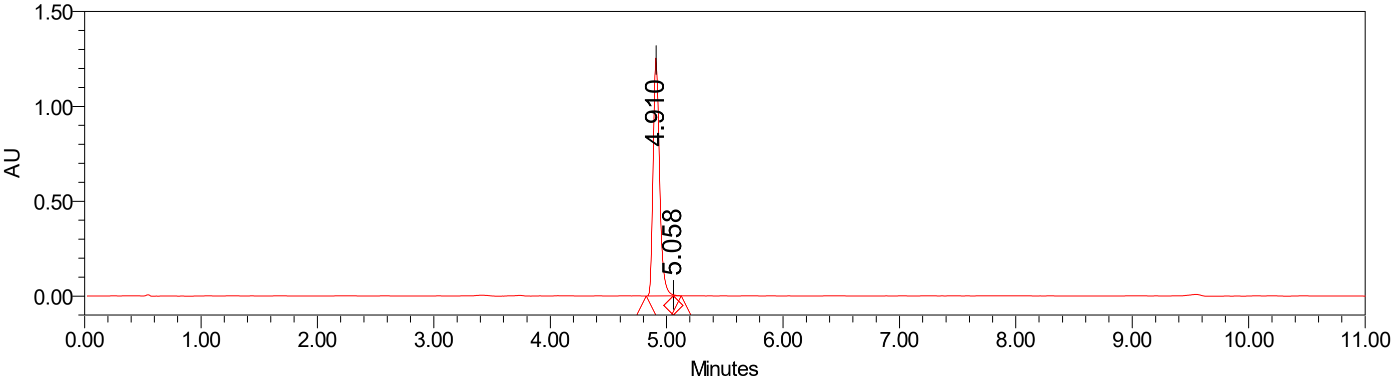

Peak Results

| | Name | RT | Area | % Area |
|---|---|---|---|---|
| 1 | | 4.910 | 4745699 | 99.85 |
| 2 | | 5.058 | 7217 | 0.15 |

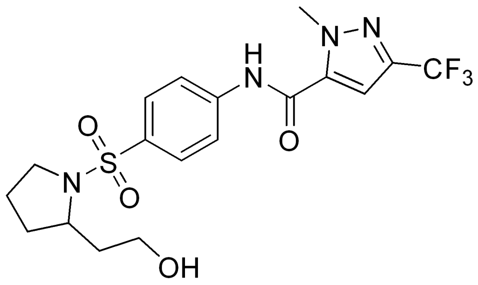

Exact Mass: 446.12

**ABS-058-Isomer-2**

### SAMPLE INFORMATION

| | | | |
|---|---|---|---|
| Sample Name : | CCC-584-104829-001-064-Pk-2 | Acquired By: | MCAnalyst |
| | | Sample Set Name: | 29122023_H |
| Vial: | 116 | Acq. Method Set: | chiral_ A_ 1ml_P1_MS |
| Injection #: | 1 | Processing Method: | PROCESS _PRO_011 |
| Injection Volume: | 21.00 ul | Channel Name: | 280.0nm |
| Run Time: | 22.0 Minutes | Proc. Chnl. Descr.: | 2998 PDA 280.0 nm (2998 |
| Date Acquired: | 29-12-2023 23:16:39 IST | | |
| Date Processed: | 30-12-2023 09:28:37 IST | | |

| | | | |
|---|---|---|---|
| Sample Name : | CCC-584-104829-001-064-Pk-2 | MobilePhase A : | n HEXANE |
| Tracker ID : | ATMEDU22023-606071 | MobilePhase B : | IPA:DCM(50:50) |
| Column Name : | CHIRALAPAK-IC (250X4.6mm,5µm) | A B : | 65:35 |
| Column ID : | M-ARD/CAL-OLD-005 | System Name : | AMC_HPLC_19 |
| Flow rate : | 1.0 ml/min | Analyst Name : | GPS |
| Comments: | REF: (588093) | | |

**Auto-Scaled Chromatogram**

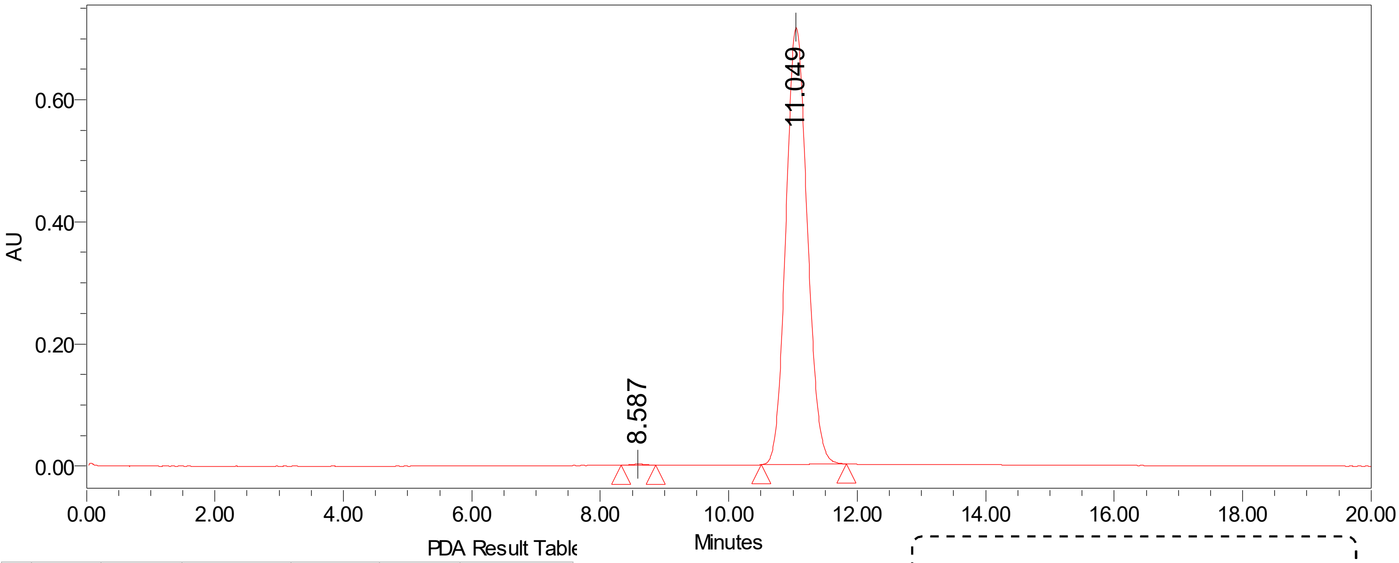

PDA Result Table

| | Name | RT | Area (µV*sec) | % Area | Width (sec) | Resolution |
|---|---|---|---|---|---|---|
| 1 | | 8.587 | 31660 | 0.19 | 32.500 | |
| 2 | | 11.049 | 16551516 | 99.81 | 79.499 | |

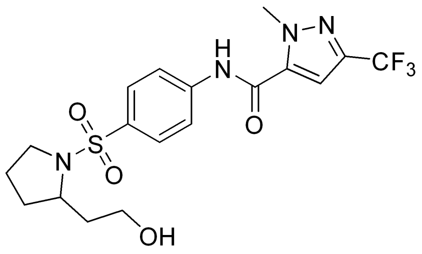

Exact Mass: 446.12

**ABS-058-Isomer-2**

### SAMPLE INFORMATION

| | | | |
|---|---|---|---|
| Sample Name : | CCC-584-104829-001-064-Pk-2+Pk1 | Acquired By: | MCAnalyst |
| Vial: | 115 | Sample Set Name: | 29122023_H |
| Injection #: | 1 | Acq. Method Set: | chiral_ A_ 1ml_P1_MS |
| Injection Volume: | 21.00 ul | Processing Method: | PROCESS _PRO_011 |
| Run Time: | 22.0 Minutes | Channel Name: | 280.0nm |
| Date Acquired: | 29-12-2023 22:53:50 IST | Proc. Chnl. Descr.: | 2998 PDA 280.0 nm (2998 |
| Date Processed: | 30-12-2023 09:27:52 IST | | |

| | | | |
|---|---|---|---|
| Sample Name : | CCC-584-104829-001-064-Pk-2+Pk1 | MobilePhase A : | n HEXANE |
| Tracker ID : | ATMEDU22023-606071+606068 | MobilePhase B : | IPA:DCM(50:50) |
| Column Name : | CHIRALAPAK-IC (250X4.6mm,5µm) | A B : | 65:35 |
| Column ID : | M-ARD/CAL-OLD-005 | System Name : | AMC_HPLC_19 |
| Flow rate : | 1.0 ml/min | Analyst Name : | GPS |
| Comments: | REF: (588093) | | |

**Auto-Scaled Chromatogram**

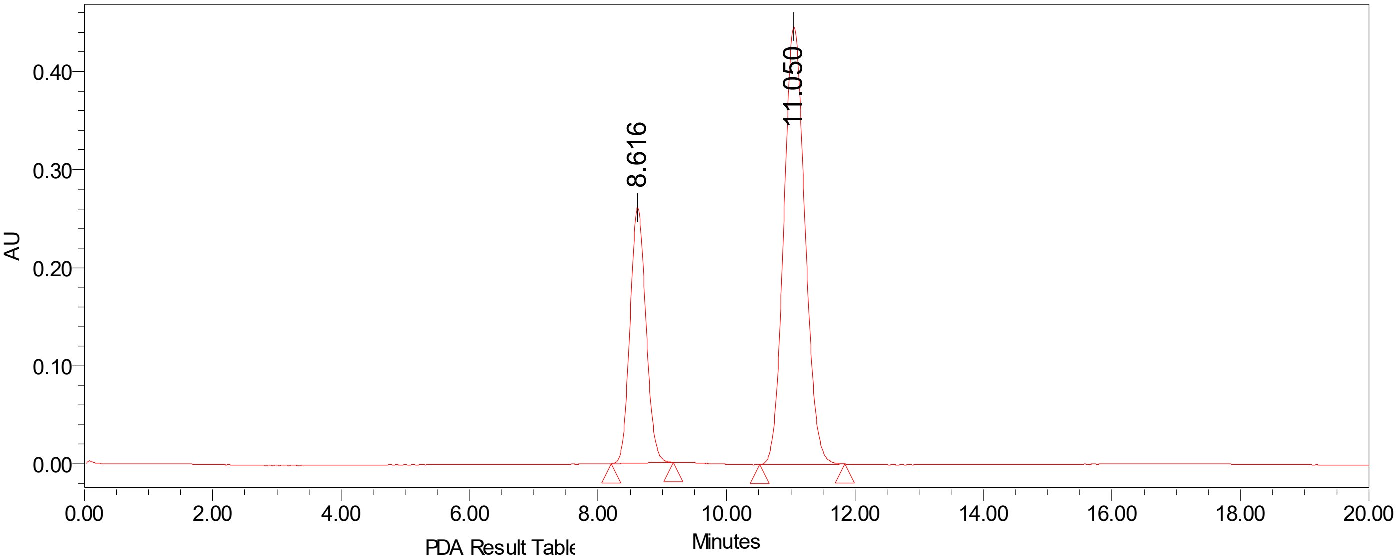

PDA Result Table

| | Name | RT | Area (µV*sec) | % Area | Width (sec) | Resolution |
|---|---|---|---|---|---|---|
| 1 | | 8.616 | 4482287 | 30.44 | 58.499 | |
| 2 | | 11.050 | 10244614 | 69.56 | 79.499 | |

CCC-584-104829-001-064-Pk-2 #800-809 RT: 1.39-1.40 AV: 3 NL: 2.49E8
T: FTMS + c ESI Full ms [100.0000-800.0000]

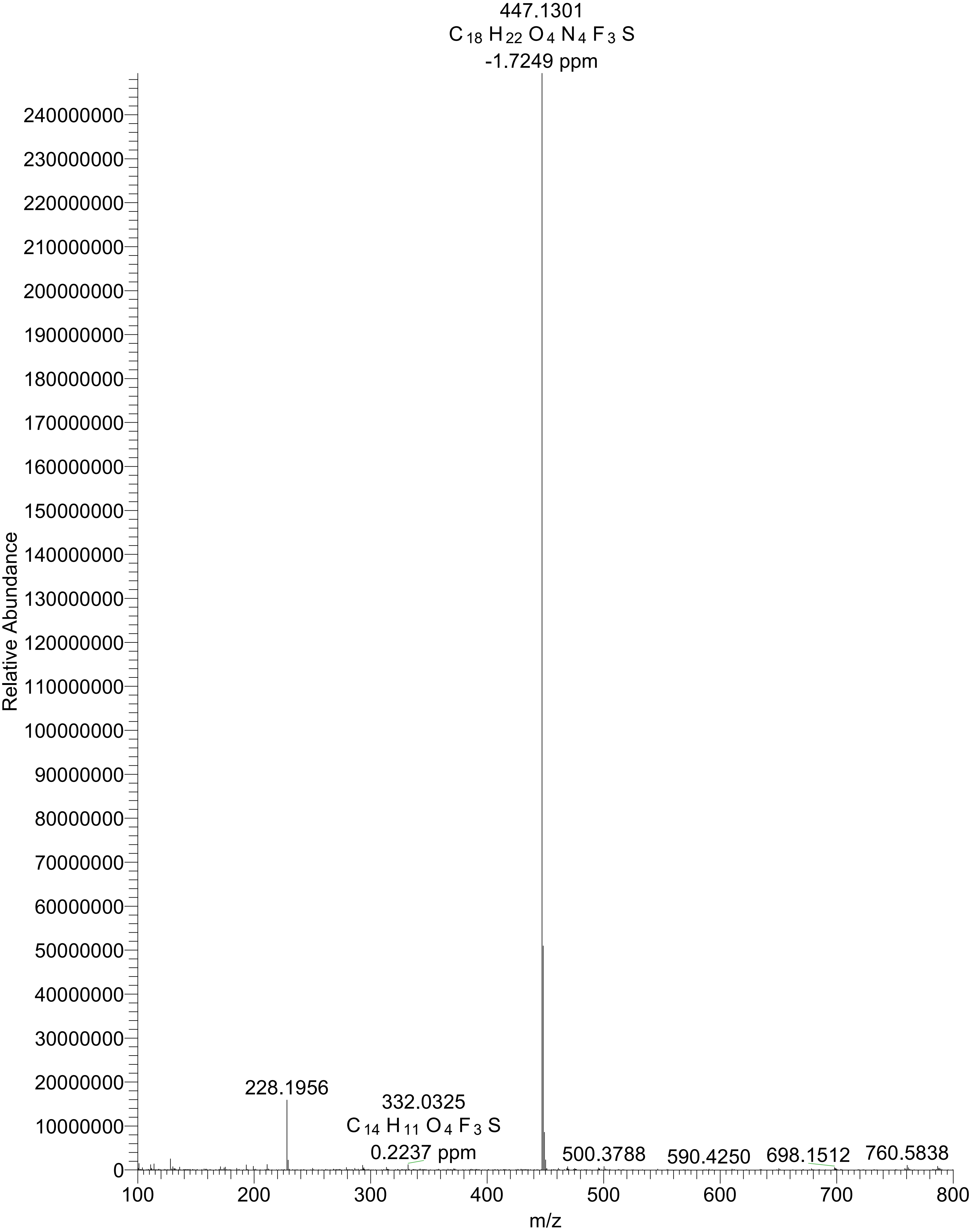

CCC-584-104829-001-064-Pk-2 #800-809 RT: 1.39-1.40 AV: 3 NL: 2.49E8
T: FTMS + c ESI Full ms [100.0000-800.0000]

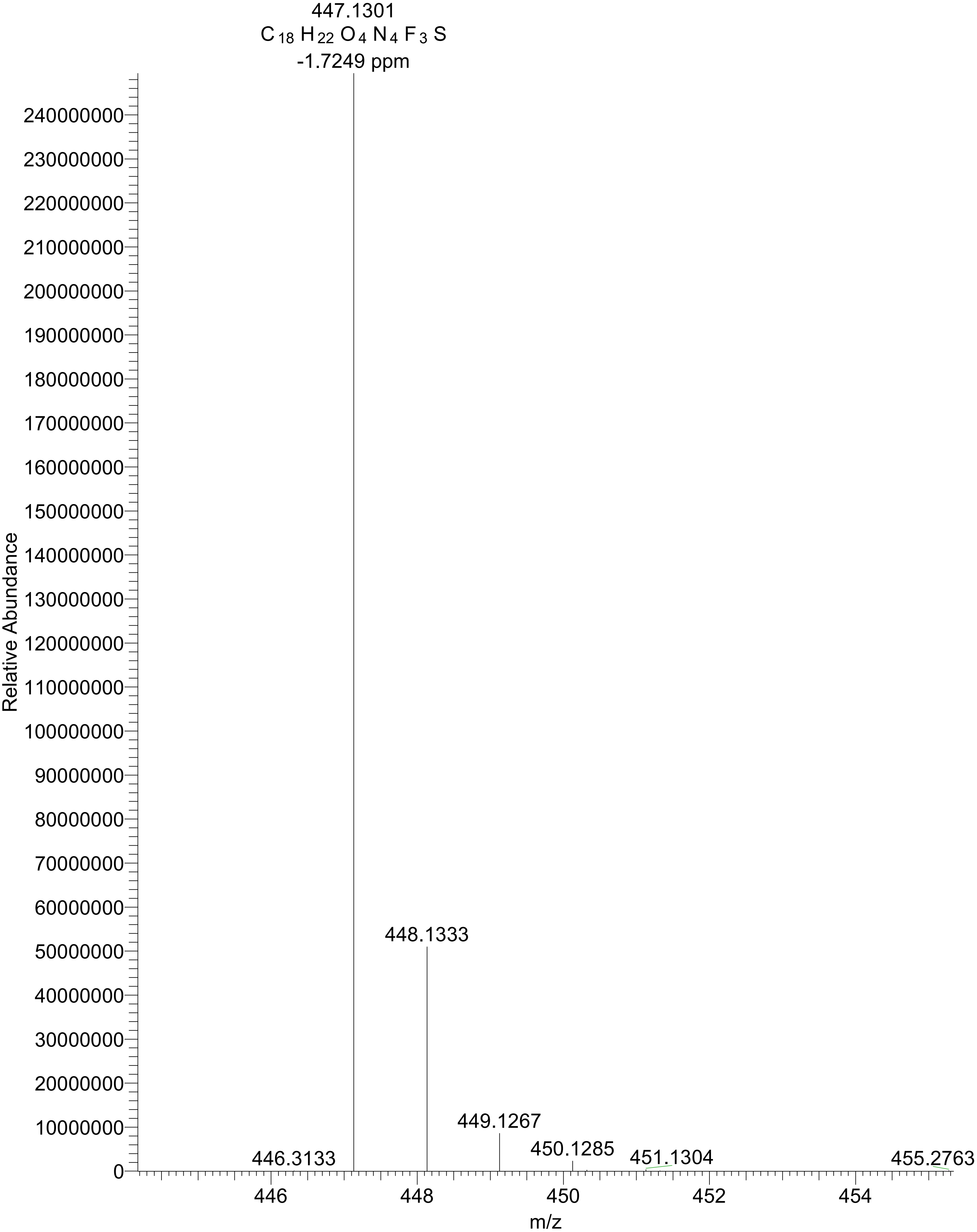

CCC-584-105174-001-29 (ERDRP-I{ATMEDU22023-57859} IN DMSO D6
FILE NO. BNM02020523BM078
BRUKER 400 MHz

Sai Make it better together

**Current Data Parameters**

| | |
| --- | --- |
| NAME | BNM02020523BM078 |
| EXPNO | 1 |
| PROCNO | 1 |

**F2 - Acquisition Parameters**

| | | |
| --- | --- | --- |
| Date_ | 20230502 | |
| Time | 16.15 | h |
| INSTRUM | Avance Neo | |
| PROBHD | Z163739_0172 ( | |
| PULPROG | zg30 | |
| TD | 32786 | |
| SOLVENT | DMSO | |
| NS | 48 | |
| DS | 2 | |
| SWH | 8196.722 | Hz |
| FIDRES | 0.500013 | Hz |
| AQ | 1.9999460 | sec |
| RG | 101 | |
| DW | 61.000 | usec |
| DE | 13.89 | usec |
| TE | 300.2 | K |
| D1 | 2.00000000 | sec |
| TD0 | 1 | |
| SFO1 | 400.3024719 | MHz |
| NUC1 | 1H | |
| P0 | 2.67 | usec |
| P1 | 8.00 | usec |
| PLW1 | 23.88899994 | W |

**F2 - Processing parameters**

| | | |
| --- | --- | --- |
| SI | 65536 | |
| SF | 400.3000027 | MHz |
| WDW | EM | |
| SSB | 0 | |
| LB | 0.30 | Hz |
| GB | 0 | |
| PC | 1.00 | |

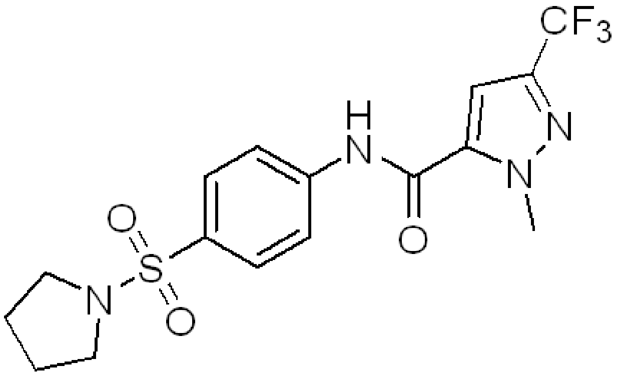

**ERDRP-INT-1-003**
Exact Mass: 402.10
Molecular Weight: 402.39

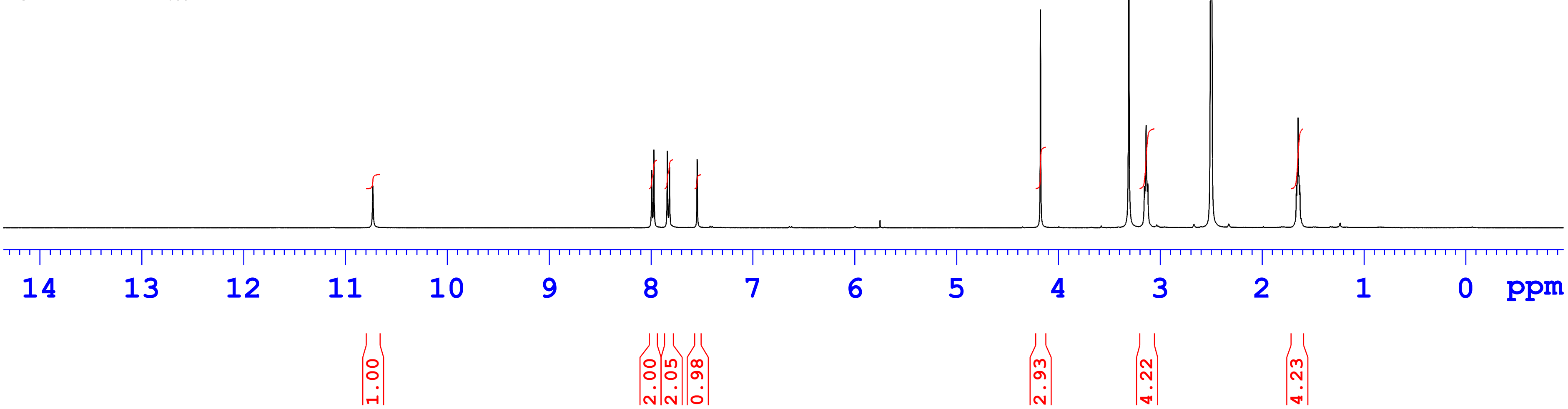

CCC-584-105174-001-29{ATMEDU22025-635579} IN DMSO-d6
C13
FILE NO-131025BM128-635579
BRUKER 400 MHz
AMC-NMR-008

Sai Make it better together

**Current Data Parameters**

| | |
|---|---|
| NAME | 131025BM128-635579 |
| EXPNO | 201 |
| PROCNO | 1 |

**F2 - Acquisition Parameters**

| | |
|---|---|
| Date_ | 20251014 |
| Time | 4.39 |
| INSTRUM | Avance Neo |
| PROBHD | Z163739_1157 |
| PULPROG | zgpg30 |
| TD | 65536 |
| SOLVENT | DMSO |
| NS | 2800 |
| DS | 4 |
| SWH | 25000.000 |
| FIDRES | 0.762939 |
| AQ | 1.3107200 |
| RG | 57 |
| DW | 0.000 |
| DE | 6.50 |
| TE | 298.2 |
| D1 | 2.00000000 |
| D11 | 0.03000000 |
| TD0 | 1 |
| SFO1 | 100.6479773 |
| NUC1 | 13C |
| P0 | 2.67 |
| P1 | 8.00 |
| PLW1 | 101.47000000 |
| SFO2 | 400.2316009 |
| NUC2 | 1H |
| CPDPRG2 | waltz65 |
| PCPD2 | 90.00 |
| PLW2 | 21.11700000 |
| PLW12 | 0.16685000 |
| PLW13 | 0.08392600 |

**F2 - Processing parameters**

| | | |
|---|---|---|
| SI | 32768 | |
| SF | 100.6379642 | MHz |
| WDW | EM | |
| SSB | 0 | |
| LB | 2.00 | Hz |
| GB | 0 | |
| PC | 1.40 | |

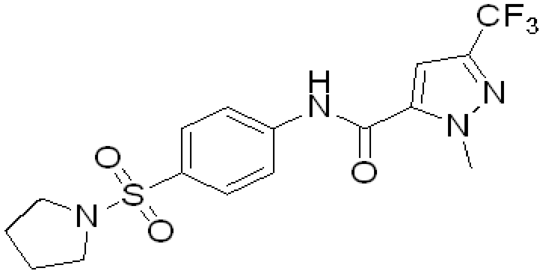

**ERDRP-INT-1-003**

Chemical Formula: $C_{16}H_{17}F_3N_4O_3S$

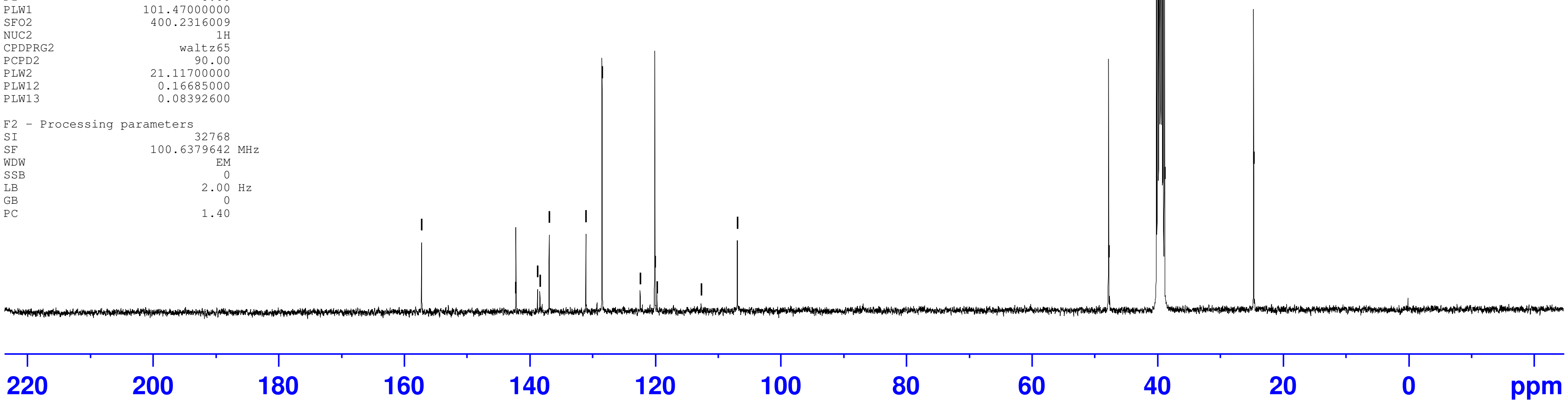

01052023_109_A

3: Diode Array
Range: 2.066e+2

| Time | Height | Area | Area% |
| --- | --- | --- | --- |
| 0.91 | 522692 | 16281.34 | 0.21 |
| 1.09 | 2989035 | 86494.45 | 1.13 |
| 1.39 | 753504 | 16449.64 | 0.22 |
| 1.46 | 2789056 | 18844.74 | 0.25 |
| 1.49 | 206716928 | 7511886.00 | 98.20 |

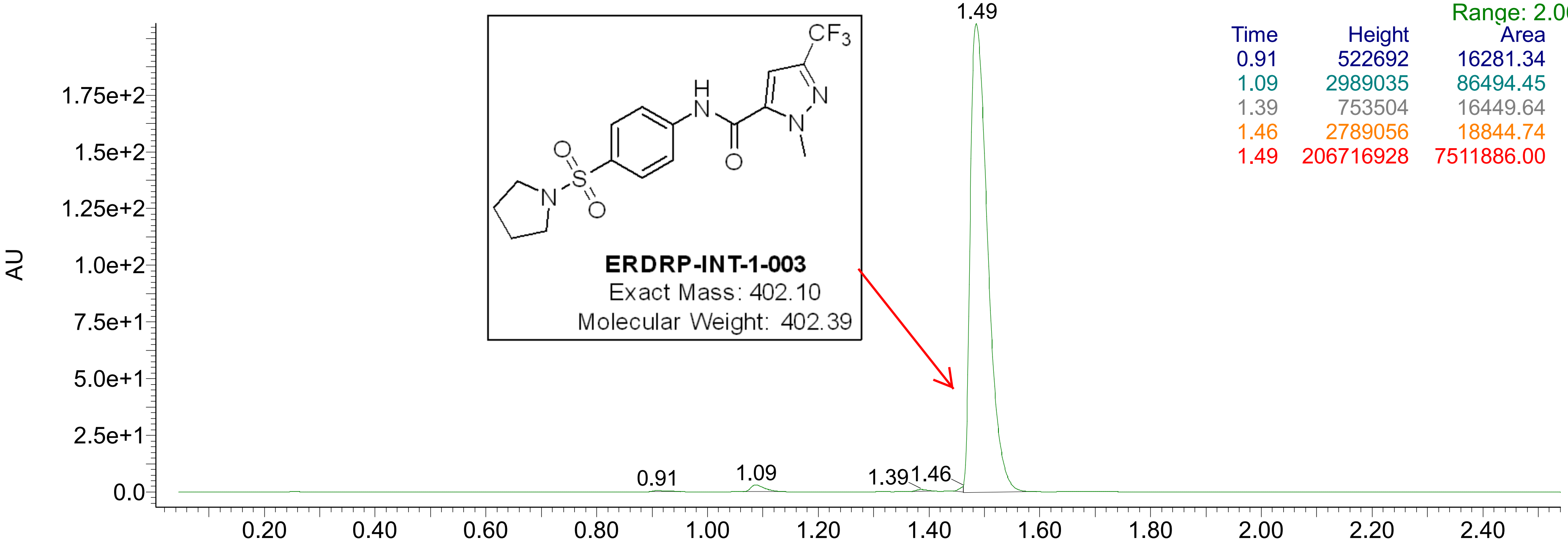

01052023_109_A

1: Scan ES+
TIC
3.04e8

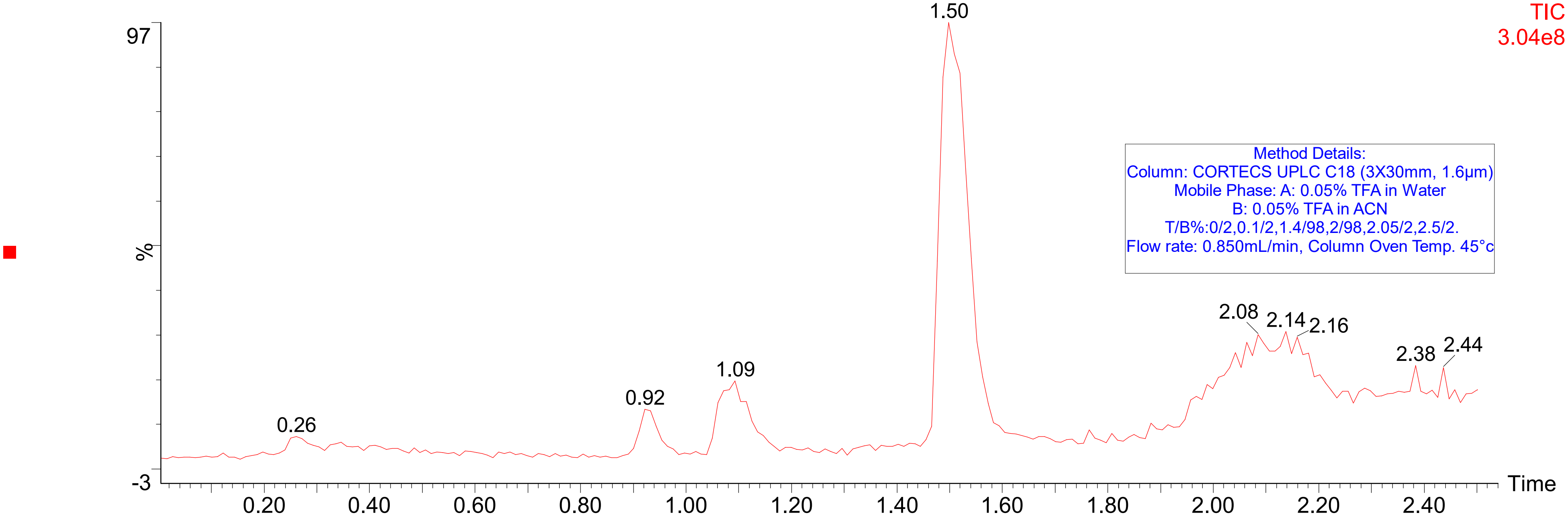

Method Details:
Column: CORTECS UPLC C18 (3X30mm, 1.6µm)
Mobile Phase: A: 0.05% TFA in Water
B: 0.05% TFA in ACN
T/B%:0/2,0.1/2,1.4/98,2/98,2.05/2,2.5/2.
Flow rate: 0.850mL/min, Column Oven Temp. 45°c

**ATMEDU22023-57858**
**CCC-584-105174-001-29 (ERDRP-I**

**SAILIFE SCIENCES.LTD**
**AMC-LCMS-18**

01052023_109_A 142 (1.509)

1: Scan ES+
1.51e8

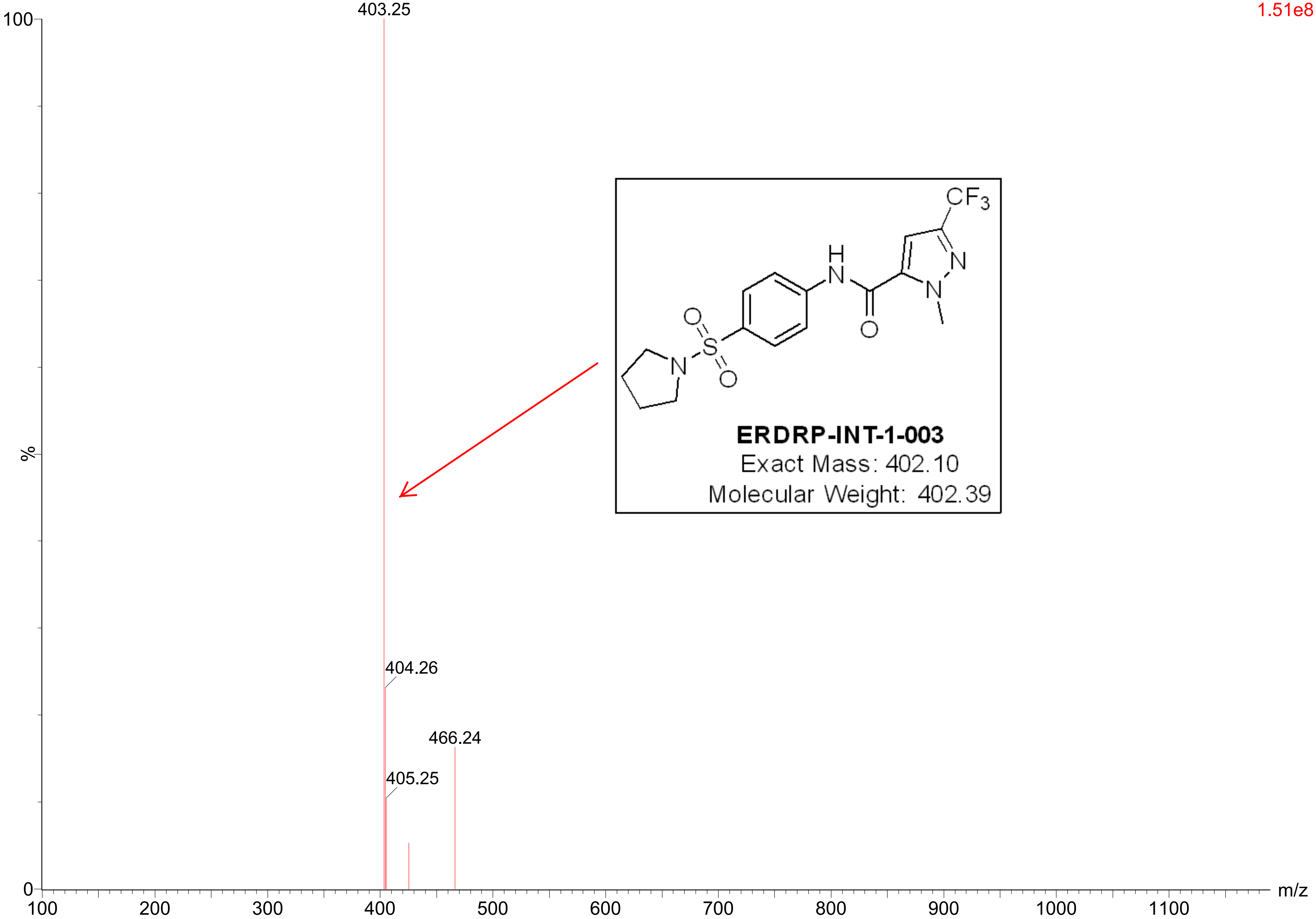

### HPLC REPORT

#### Sample Information

Acquired by : Admin<br>
Date Acquired : 5/8/2023 8:24:34 PM<br>
Sample Name : ATR<br>
Sample ID : CCC-105174-001-029<br>
Data File : 031.lcd<br>
Method File :HPLC-X-SELECT TFA METHOD_1.2ML-NEW.lcm<br>
AR number :ATMEDU22023-74205

Method:- HPLC_X-Select(TFA)<br>
Column : X-Select CSH C18 (4.6*150) mm 5u<br>
Mobile Phase: A - 0.1% TFA in water<br>
B - Acetonitrile<br>
Inj Volume; 5.0µL,<br>
Flow Rate: 1.2. mL/minute<br>
Gradient program: Time(min)/ B Conc. : 0.01/5, 1.0/5, 8.0/100, 12.0/100, 14.0/5, 18.0/5

#### Chromatogram

ATR E:\AMC\AMC-HPLC-20\DATA\2023\May\08\Samples\031.lcd

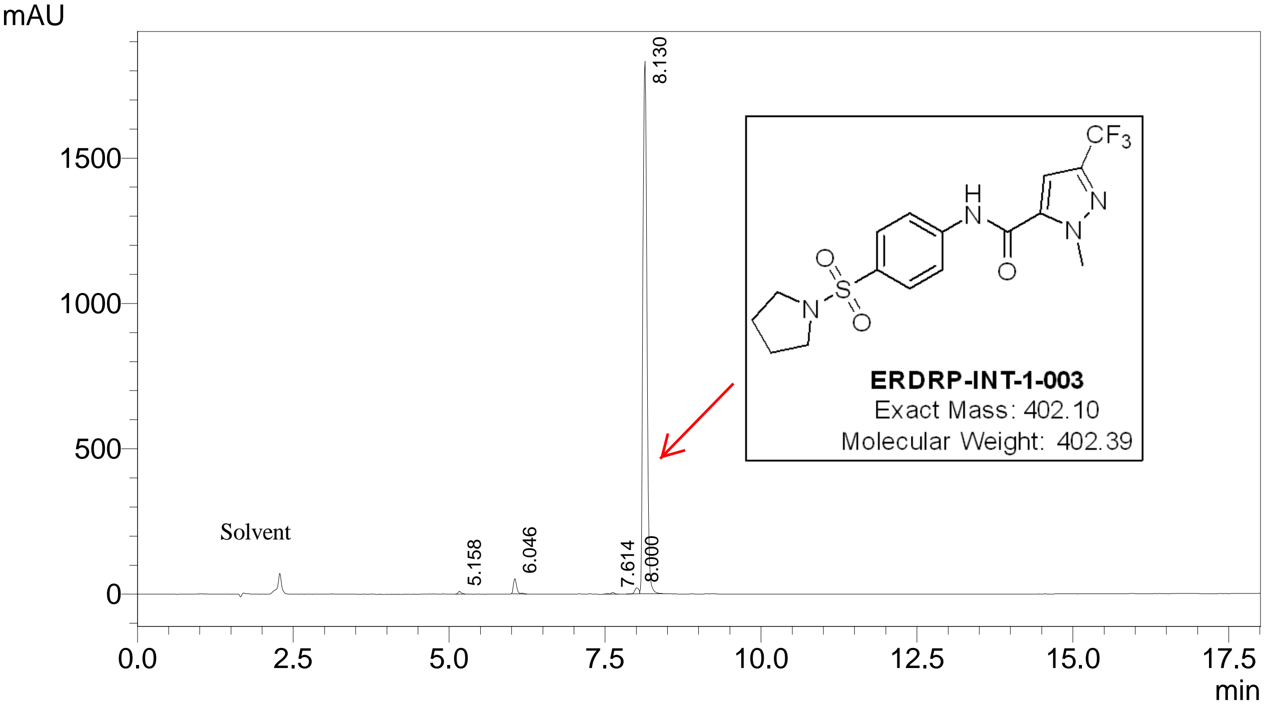

1 PDA Multi 1 / 210nm - 400nm 4nm

#### PeakTable

PDA Ch1 210nm - 400nm 4nm

| Peak# | Ret. Time | Area | Area % | Peak Purity Index |
| --- | --- | --- | --- | --- |
| 1 | 5.158 | 33438 | 0.395 | 0.99985 |
| 2 | 6.046 | 188886 | 2.232 | 0.44073 |
| 3 | 7.614 | 21811 | 0.258 | 0.32403 |
| 4 | 8.000 | 97440 | 1.151 | 0.97019 |
| 5 | 8.130 | 8120479 | 95.963 | 0.99996 |
| Total | | 8462054 | 100.000 | |

CCC_584_105174_001_29 #1591 RT: 4.05 AV: 1 NL: 1.30E7
T: FTMS + c ESI Full ms [100.0000-1000.0000]

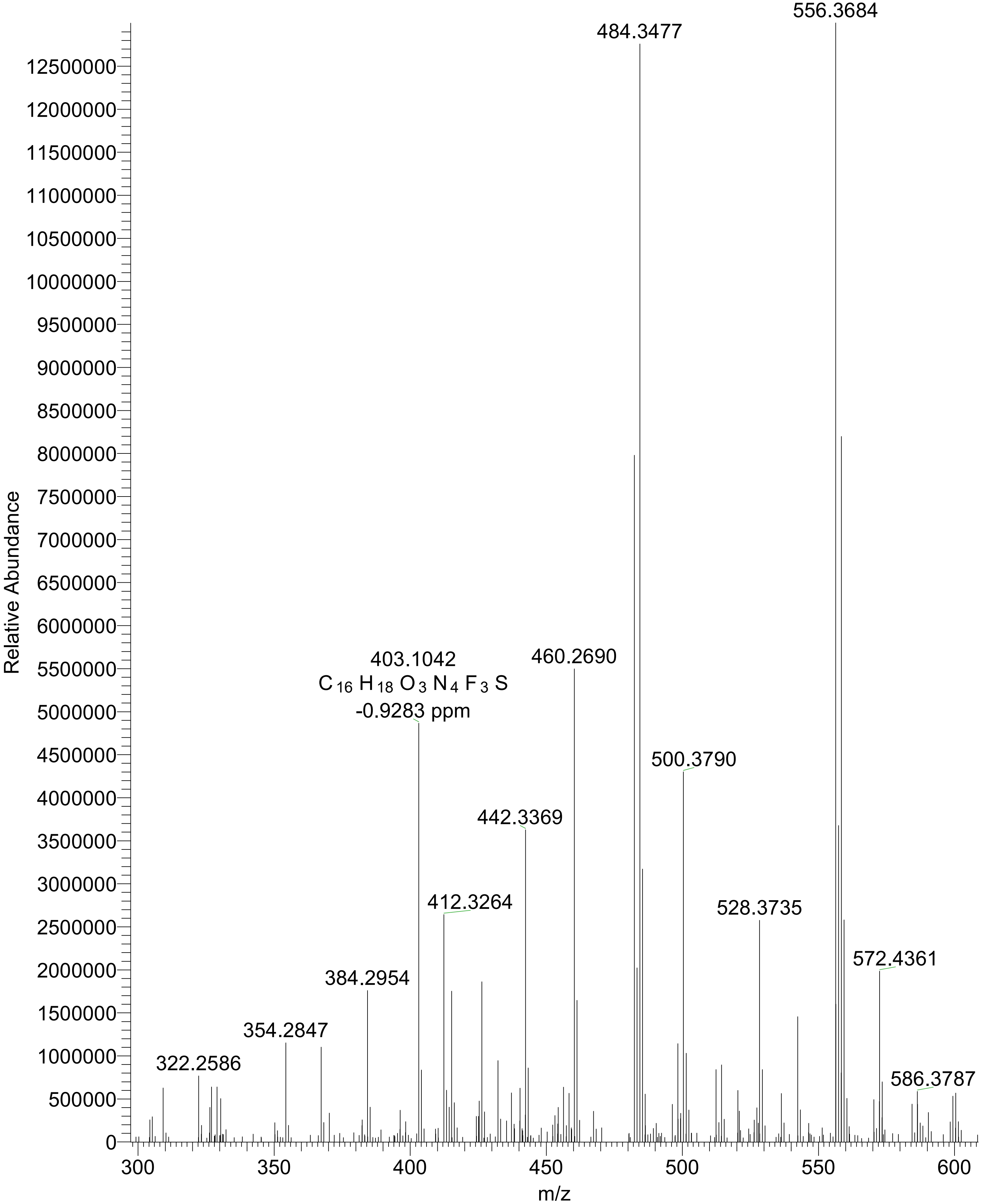

CCC_584_105174_001_29 #1587-1601 RT: 4.04-4.06 AV: 3 NL: 4.63E6
T: FTMS + c ESI Full ms [100.0000-1000.0000]

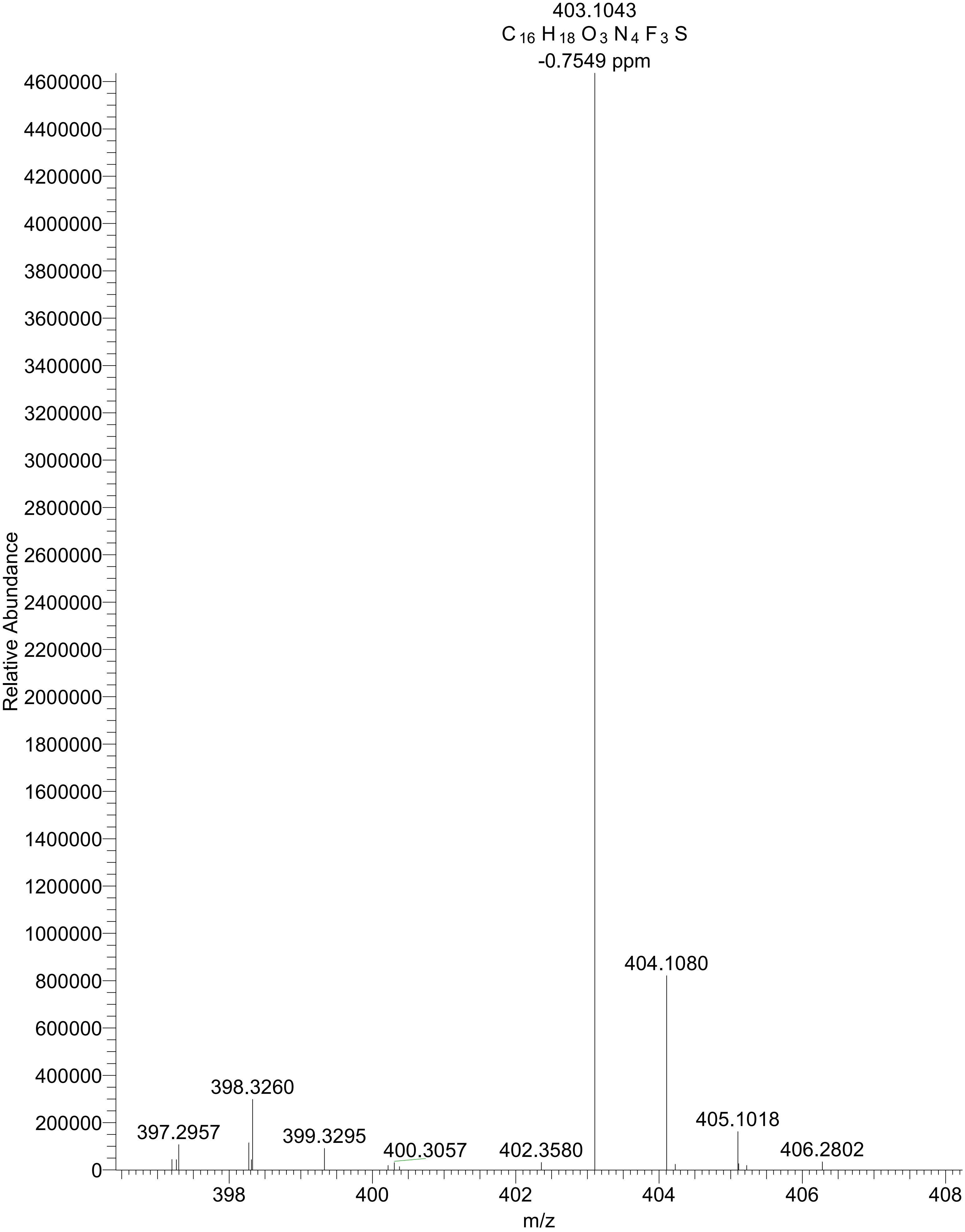

CCC-584-104829-001-048-Pk-2{ATMEDU22023-590950}    IN DMSO-D6
FILE NO. BNM02221223BM113
BRUKER 400 MHz

Sai
Make it better together

**Current Data Parameters**

| | |
|---|---|
| NAME | BNM02221223BM113 |
| EXPNO | 1 |
| PROCNO | 1 |

**F2 - Acquisition Parameters**

| | | |
|---|---|---|
| Date_ | 20231222 | |
| Time | 21.48 | h |
| INSTRUM | Avance Neo | |
| PROBHD | Z163739_0172 ( | |
| PULPROG | zg30 | |
| TD | 32668 | |
| SOLVENT | DMSO | |
| NS | 32 | |
| DS | 2 | |
| SWH | 8196.722 | Hz |
| FIDRES | 0.501820 | Hz |
| AQ | 1.9927480 | sec |
| RG | 101 | |
| DW | 61.000 | usec |
| DE | 13.89 | usec |
| TE | 300.2 | K |
| D1 | 2.00000000 | sec |
| TD0 | 1 | |
| SFO1 | 400.3024719 | MHz |
| NUC1 | 1H | |
| P0 | 2.67 | usec |
| P1 | 8.00 | usec |
| PLW1 | 22.38100052 | W |

**F2 - Processing parameters**

| | | |
|---|---|---|
| SI | 65536 | |
| SF | 400.3000024 | MHz |
| WDW | EM | |
| SSB | 0 | |
| LB | 0.30 | Hz |
| GB | 0 | |
| PC | 1.00 | |

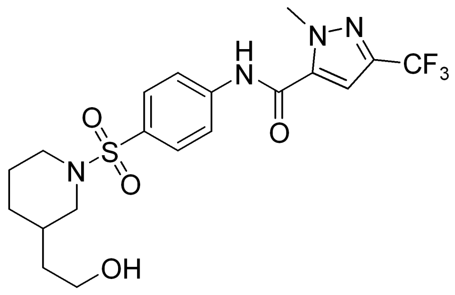

Exact Mass: 460.14

**ABS-064-Isomer-2**

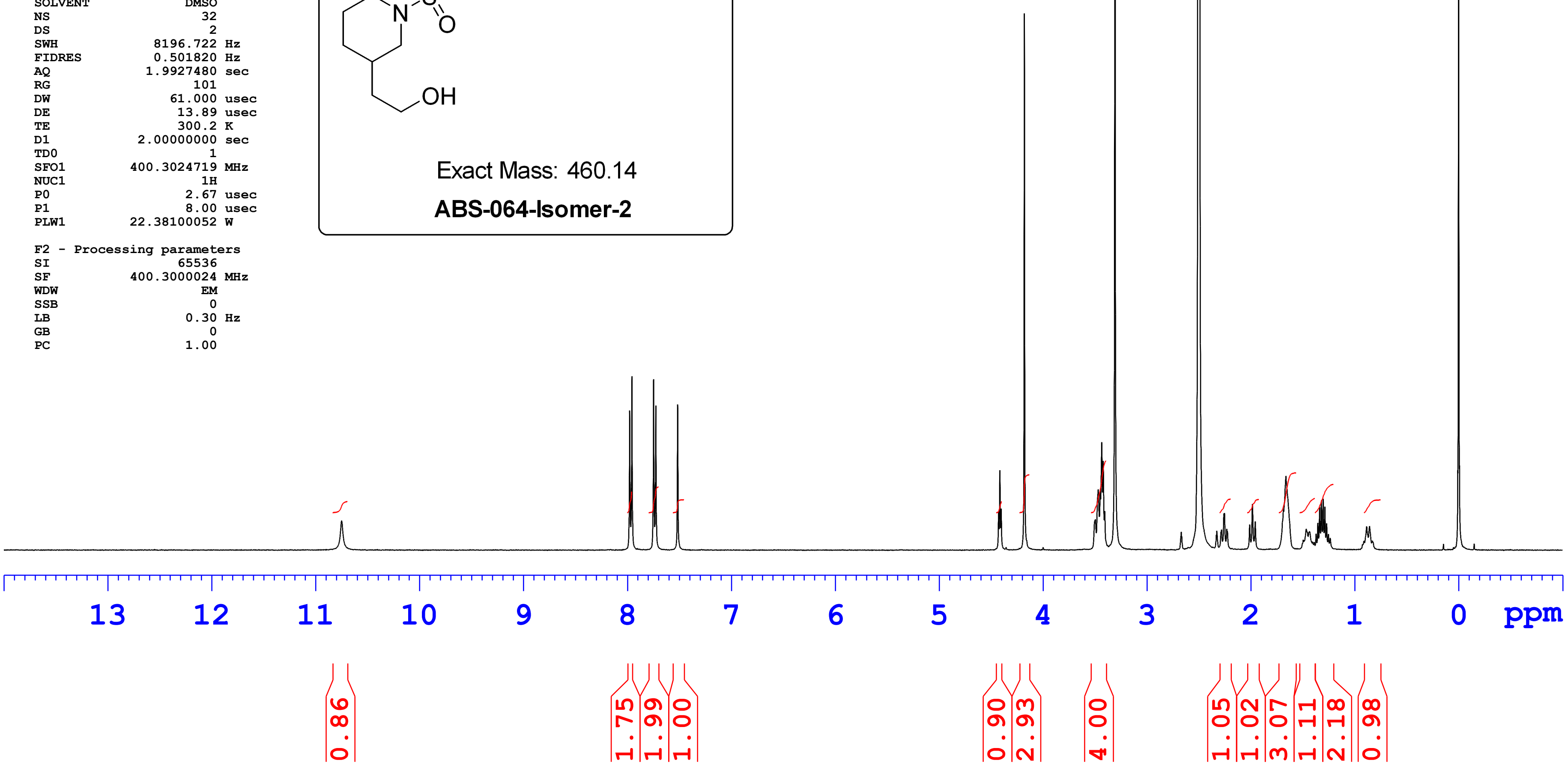

CCC-584-104829-001-048-Pk-2{ATMEDU22025-654250} IN DMSO-d6
1H
FILE NO: 171025BM101-654250
BRUKER 400MHZ
AMC-NMR-09

Sai
Make it better together

| Current Data Parameters | |
|---|---|
| NAME | 171025BM101-654250 |
| EXPNO | 13 |
| PROCNO | 1 |

| F2 - Acquisition Parameters | |
|---|---|
| Date_ | 20251020 |
| Time | 9.03 |
| INSTRUM | Avance |
| PROBHD | Z163739_1187 |
| PULPROG | zgpg30 |
| TD | 65536 |
| SOLVENT | DMSO |
| NS | 5000 |
| DS | 4 |
| SWH | 23809.524 |
| FIDRES | 0.726609 |
| AQ | 1.3762560 |
| RG | 101 |
| DW | 0.000 |
| DE | 6.50 |
| TE | 298.1 |
| D1 | 2.00000000 |
| D11 | 0.03000000 |
| TD0 | 1 |
| SFO1 | 100.6731249 |
| NUC1 | 13C |
| P0 | 2.67 |
| P1 | 8.00 |
| PLW1 | 104.70000000 |
| SFO2 | 400.3316013 |
| NUC2 | 1H |
| CPDPRG2 | waltz65 |
| PCPD2 | 90.00 |
| PLW2 | 24.17200000 |
| PLW12 | 0.19099000 |
| PLW13 | 0.09606600 |

| F2 - Processing parameters | | |
|---|---|---|
| SI | 32768 | |
| SF | 100.6631089 | MHz |
| WDW | EM | |
| SSB | 0 | |
| LB | 1.00 | Hz |
| GB | 0 | |
| PC | 1.40 | |

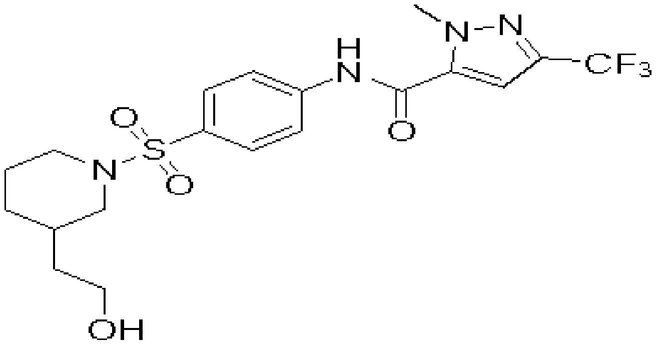

**ABS-064-Isomer-2**

Chemical Formula: $C_{19}H_{23}F_3N_4O_4S$
Exact Mass: 460.14

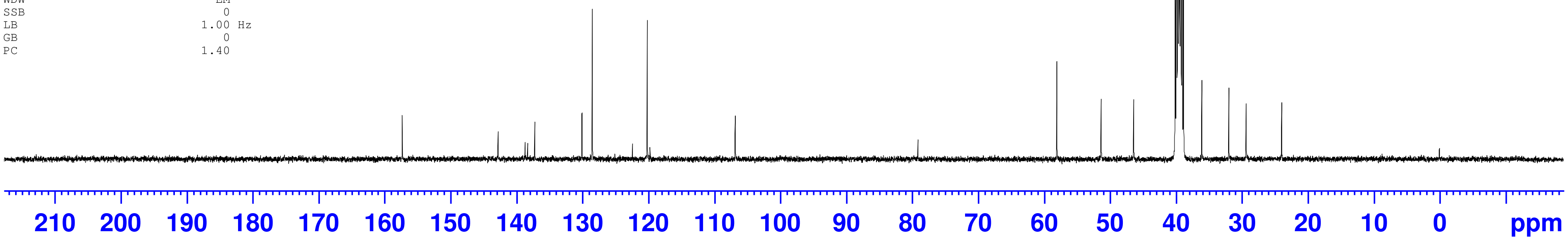

22122023_149A

3: Diode Array
Range: 9.514e+1

| Time | Height | Area | Area% |
| --- | --- | --- | --- |
| 2.07 | 99440 | 1132.71 | 0.08 |
| 2.14 | 95033944 | 1392192.00 | 99.49 |
| 2.29 | 461110 | 5933.96 | 0.42 |

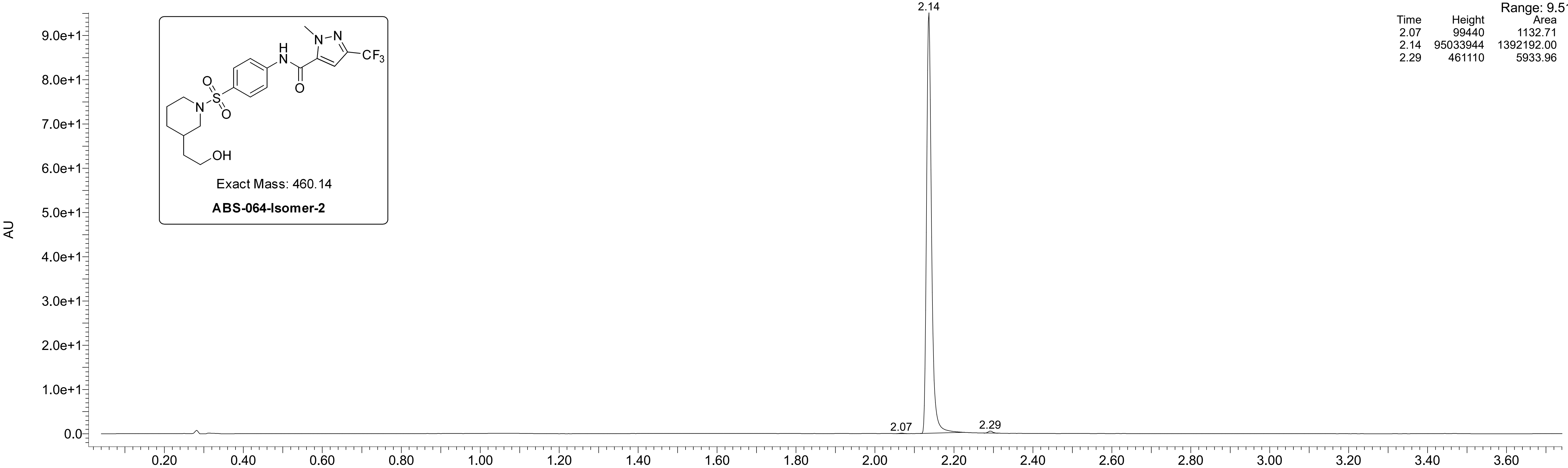

Exact Mass: 460.14

**ABS-064-Isomer-2**

22122023_149A

1: Scan ES+
TIC
2.06e8

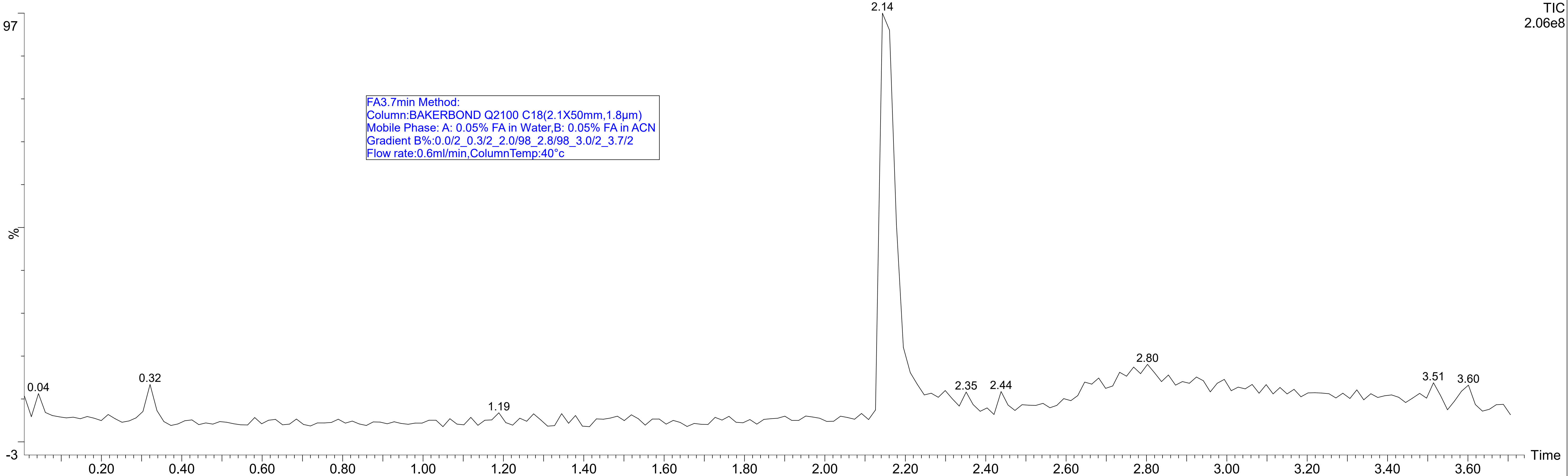

FA3.7min Method:
Column:BAKERBOND Q2100 C18(2.1X50mm,1.8µm)
Mobile Phase: A: 0.05% FA in Water,B: 0.05% FA in ACN
Gradient B%:0.0/2_0.3/2_2.0/98_2.8/98_3.0/2_3.7/2
Flow rate:0.6ml/min,ColumnTemp:40°c

**SAMPLE ID:CCC-584-104829-001-048-Pk-2**
**TRF NO:ATMEDU22023-590949**
**Vial NO:1:F,5**

**Sai Life Sciences Limited**
**LCMS REPORT**

**Date of Analysis:22-Dec-2023;21:28:32**
**Instrument ID:AMC-LCMS-16**

22122023_149A 125 (2.161)

1: Scan ES+
1.08e8

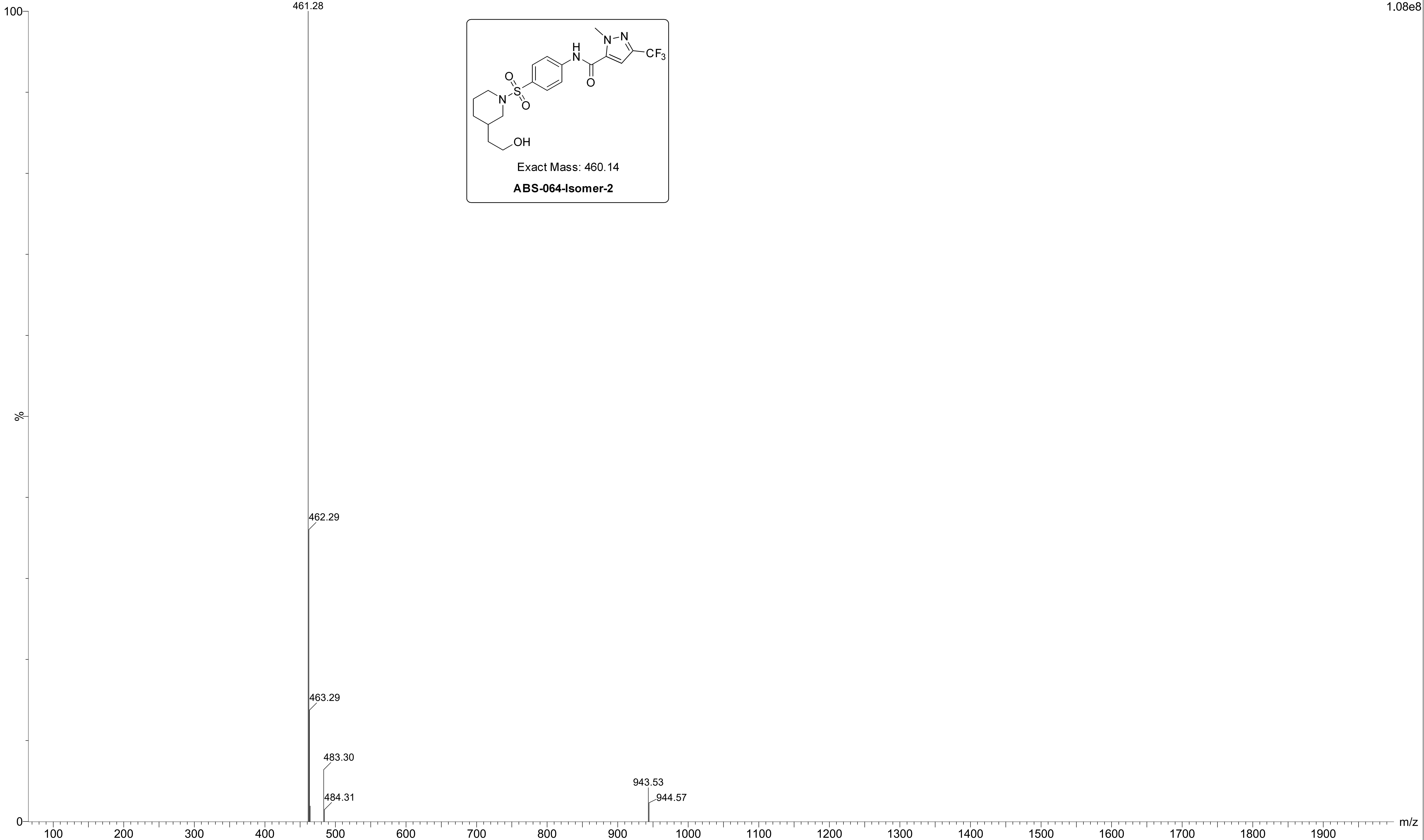

**SAMPLE ID:CCC-584-104829-001-048-Pk-2**
**TRF NO:ATMEDU22023-590949**
**Vial NO:1:F,5**

**Sai Life Sciences Limited**
**LCMS REPORT**

**Date of Analysis:22-Dec-2023;21:28:32**
**Instrument ID:AMC-LCMS-16**

22122023_149A 125 (2.161)

1: Scan ES+
1.08e8

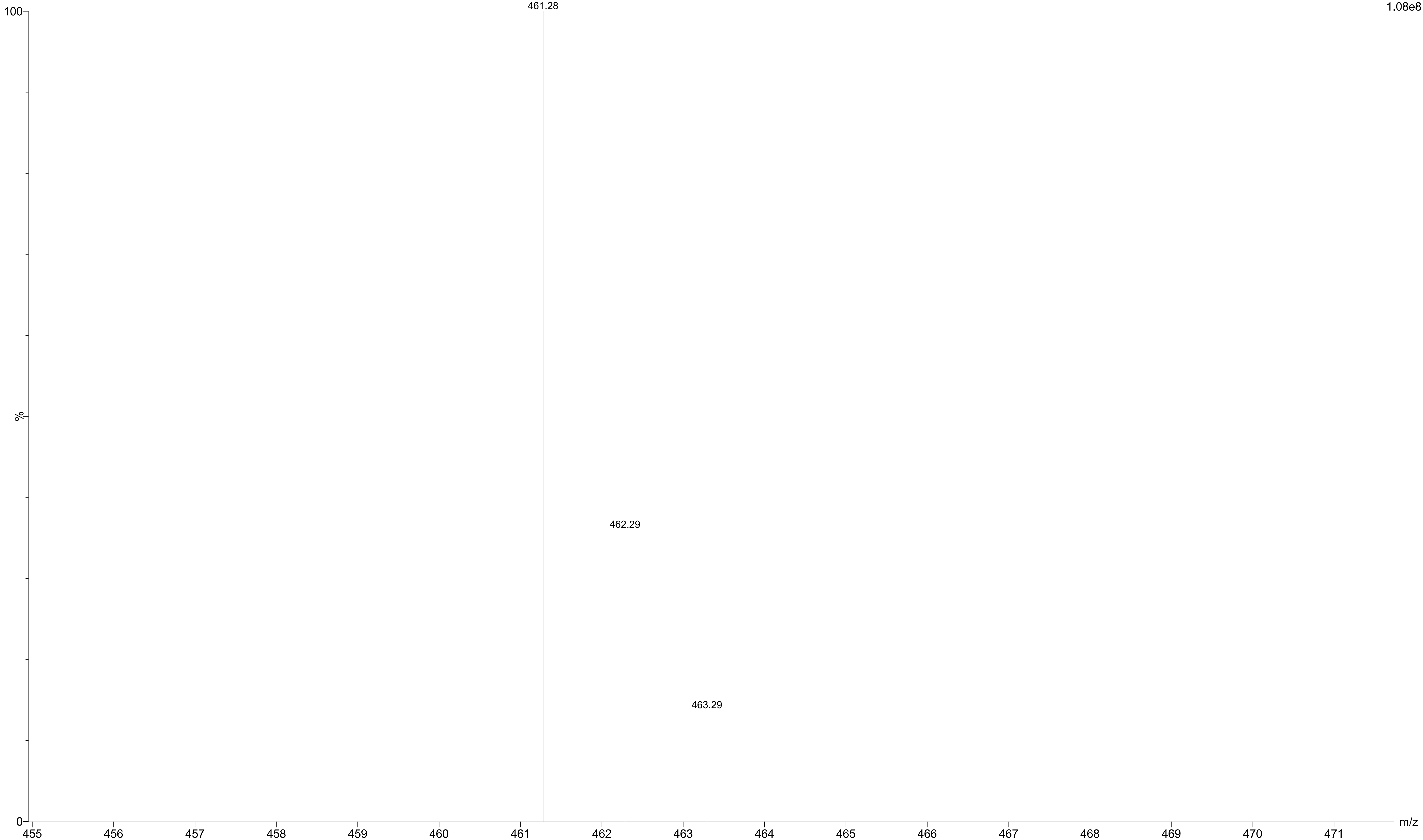

### SAILIFE SCIENCE LTD
### HPLC REPORT

| | | | |
|---|---|---|---|
| Sample Name: | CCC-584-104829-001-048-Pk-2 | Acquired By: | MCAnalyst |
| Sample Type: | ATR | Sample Set Name: | 22DEC |
| Vial: | 1:C,7 | Acq. Method Set: | BAKERBOND_11M_TFA_MTH |
| Injection #: | 1 | Processing Method: | 001 |
| Injection Volume: | 1.50 ul | Channel Name: | PDA Max Plot 210.0 - 400.0 |
| Run Time: | 11.0 Minutes | Proc. Chnl. Descr.: | PDA Spectrum PDA MaxPlot (190.0 |
| TRF No: | ATMEDU22023-590947 | | |
| Date Acquired: | 22-12-2023 22:11:39 IST | | |
| Date Processed: | 22-12-2023 22:26:44 IST | | |

Column: BAKERBOND 1.8um C18,100 mm X 2.1 mm
Mobile Phase A: 0.05% TFA in Water
Mobile Phase B: 0.05% TFA in Acetonitrile
Colum Temperature: 50°C
Flow Rate: 0.5 mL/ min
Gradient: 0/5, 1/5, 6/90, 8.5/90, 8.8/5, 11/5
Diluent: ACN : Water
Instrument ID: AMC-UPLC-05

#### Auto-Scaled Chromatogram

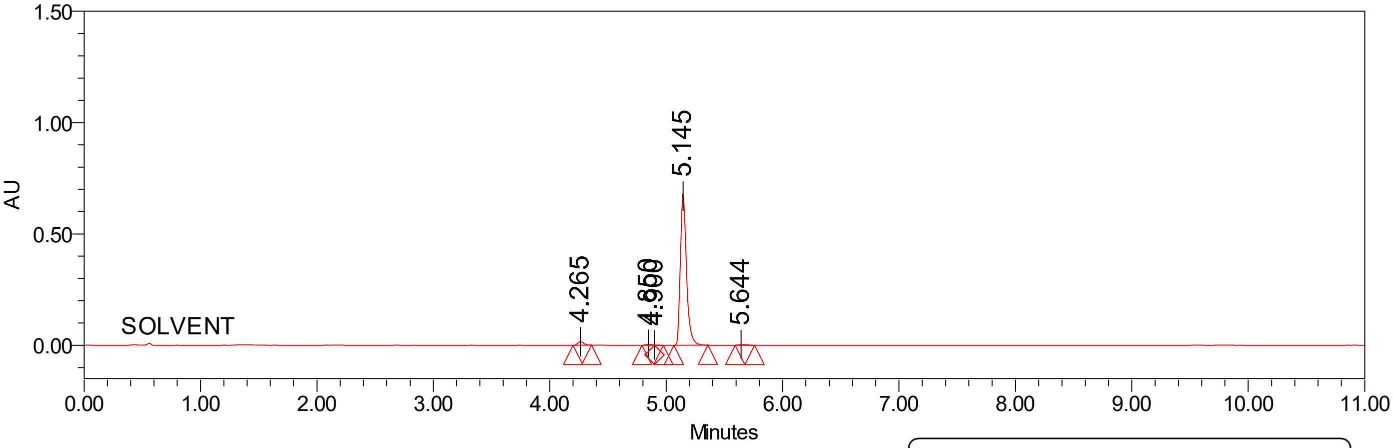

Peak Results

| | Name | RT | Area | % Area |
|---|---|---|---|---|
| 1 | | 4.265 | 55883 | 2.15 |
| 2 | | 4.850 | 14814 | 0.57 |
| 3 | | 4.900 | 2628 | 0.10 |
| 4 | | 5.145 | 2510928 | 96.62 |
| 5 | | 5.644 | 14382 | 0.55 |

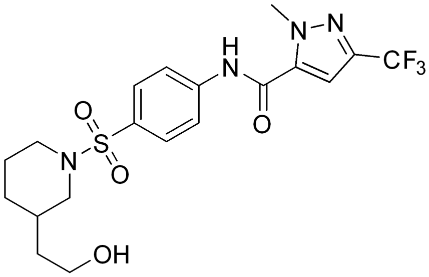

Exact Mass: 460.14

**ABS-064-Isomer-2**

Sai
make it better together

**D:\2023\HPLC-05\DATA\DEC-2023\22122023 A15.lcd**

**Acquired by : GPS**
**Sample Name : CCC-584-104829-001-048-Pk-2+1 CO**
**Sample ID : ATMEDU22023-590948+590941**
**Vail # : 32**
**Injection Volume : 10 uL**
**Data File Name : 22122023 A15.lcd**
**Method File Name : met-B.lcm**
**Report File Name : Default.lcr**
**Data Acquired : 12/22/2023 11:16:41 PM**
**Description : COLUMN :CHIRALPAK IG (250X4.6mm,5µm)**
**M.P-A : MEOH (100%)**
**A : 100**
**Flow : 1.0 ML/MIN**
**COLUMN ID:M-ARD-CAL/OLD-010**
**PUR REF:562864**

**CCC-584-104829-001-048-Pk-2+1 CO D:\2023\HPLC-05\DATA\DEC-2023\22122023 A15.lcd**

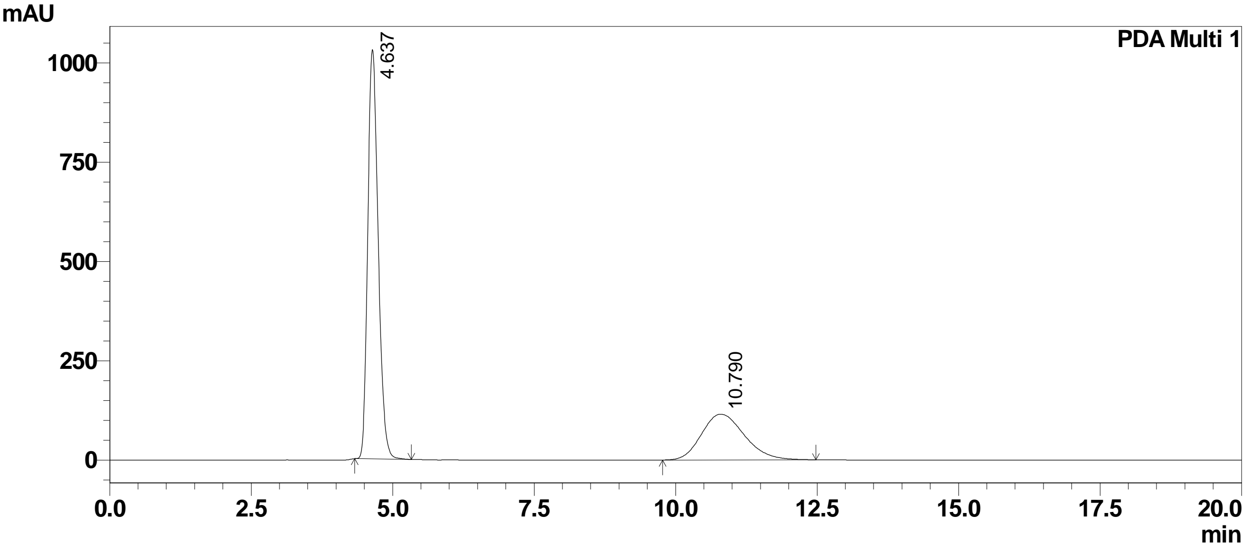

1 PDA Multi 1/280nm 4nm

**PeakTable**

**PDA Ch1 280nm 4nm**

| Peak# | Ret. Time | Area | Height | Area % |
| --- | --- | --- | --- | --- |
| 1 | 4.637 | 13246888 | 1031263 | 68.526 |
| 2 | 10.790 | 6084393 | 115173 | 31.474 |
| Total | | 19331281 | 1146436 | 100.000 |

**D:\2023\HPLC-05\DATA\DEC-2023\22122023 A16.lcd**

**Acquired by : GPS**
**Sample Name : CCC-584-104829-001-048-Pk-2**
**Sample ID : ATMEDU22023-590948**
**Vail # : 33**
**Injection Volume : 10 uL**
**Data File Name : 22122023 A16.lcd**
**Method File Name : met-B.lcm**
**Report File Name : Default.lcr**
**Data Acquired : 12/22/2023 11:37:59 PM**
**Description : COLUMN :CHIRALPAK IG (250X4.6mm,5µm)**
**M.P-A : MEOH (100%)**
**A : 100**
**Flow : 1.0 ML/MIN**
**COLUMN ID:M-ARD-CAL/OLD-010**
**PUR REF:562864**

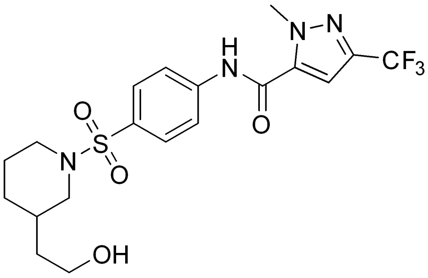

Exact Mass: 460.14

**ABS-064-Isomer-2**

**CCC-584-104829-001-048-Pk-2 D:\2023\HPLC-05\DATA\DEC-2023\22122023 A16.lcd**

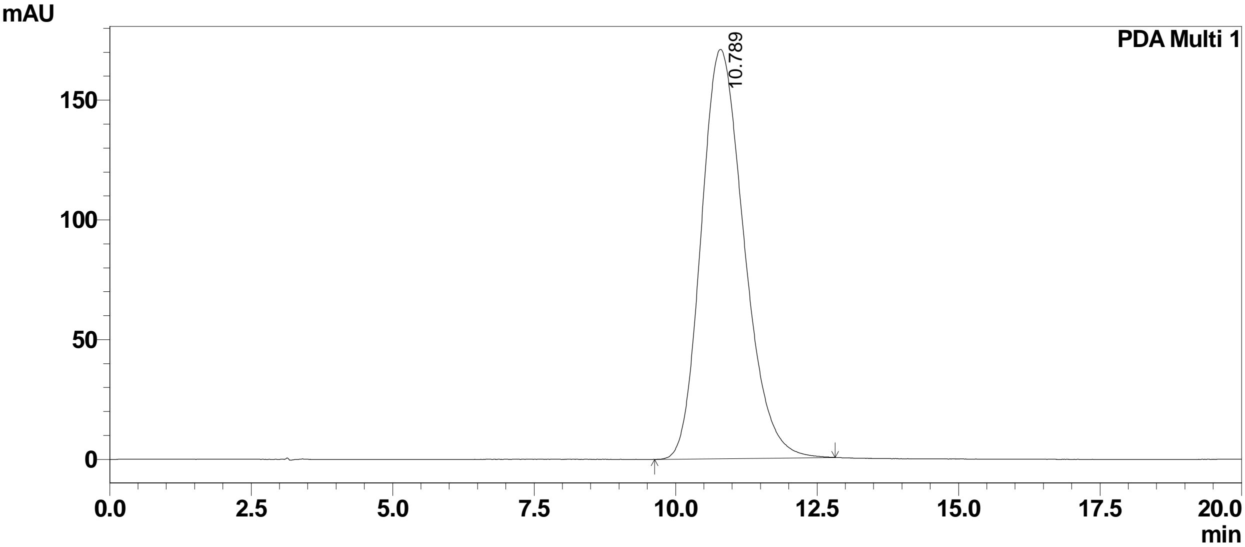

1 PDA Multi 1/280nm 4nm

**PeakTable**

**PDA Ch1 280nm 4nm**

| Peak# | Ret. Time | Area | Height | Area % |
|---|---|---|---|---|
| 1 | 10.789 | 9005928 | 170936 | 100.000 |
| Total | | 9005928 | 170936 | 100.000 |

CCC-584-104829-001-048-Pk-2 #811-845 RT: 1.40-1.46 AV: 9 NL: 6.22E7
T: FTMS + c ESI Full ms [100.0000-800.0000]

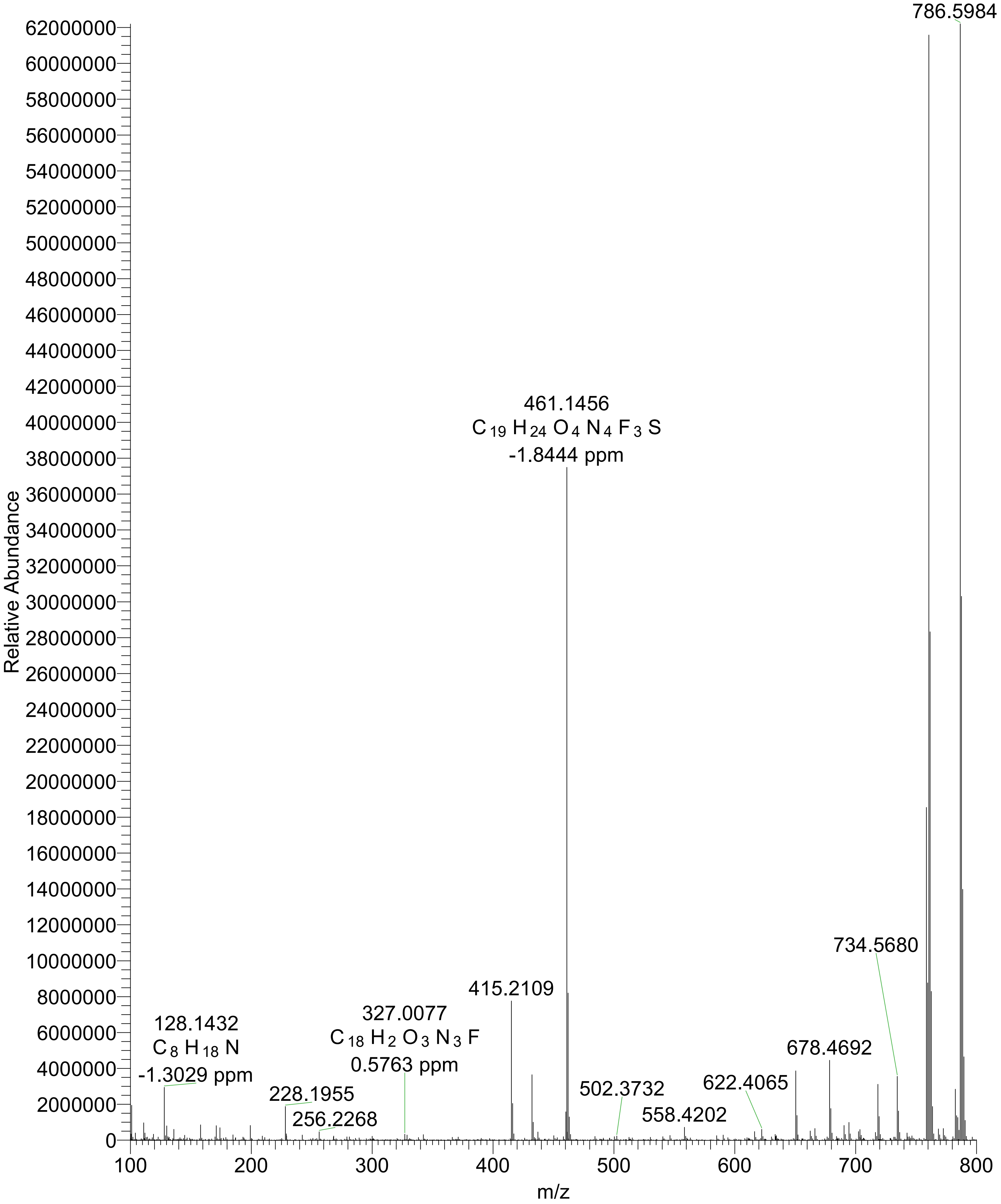

CCC-584-104829-001-048-Pk-2 #811-845 RT: 1.40-1.46 AV: 9 NL: 3.75E7
T: FTMS + c ESI Full ms [100.0000-800.0000]

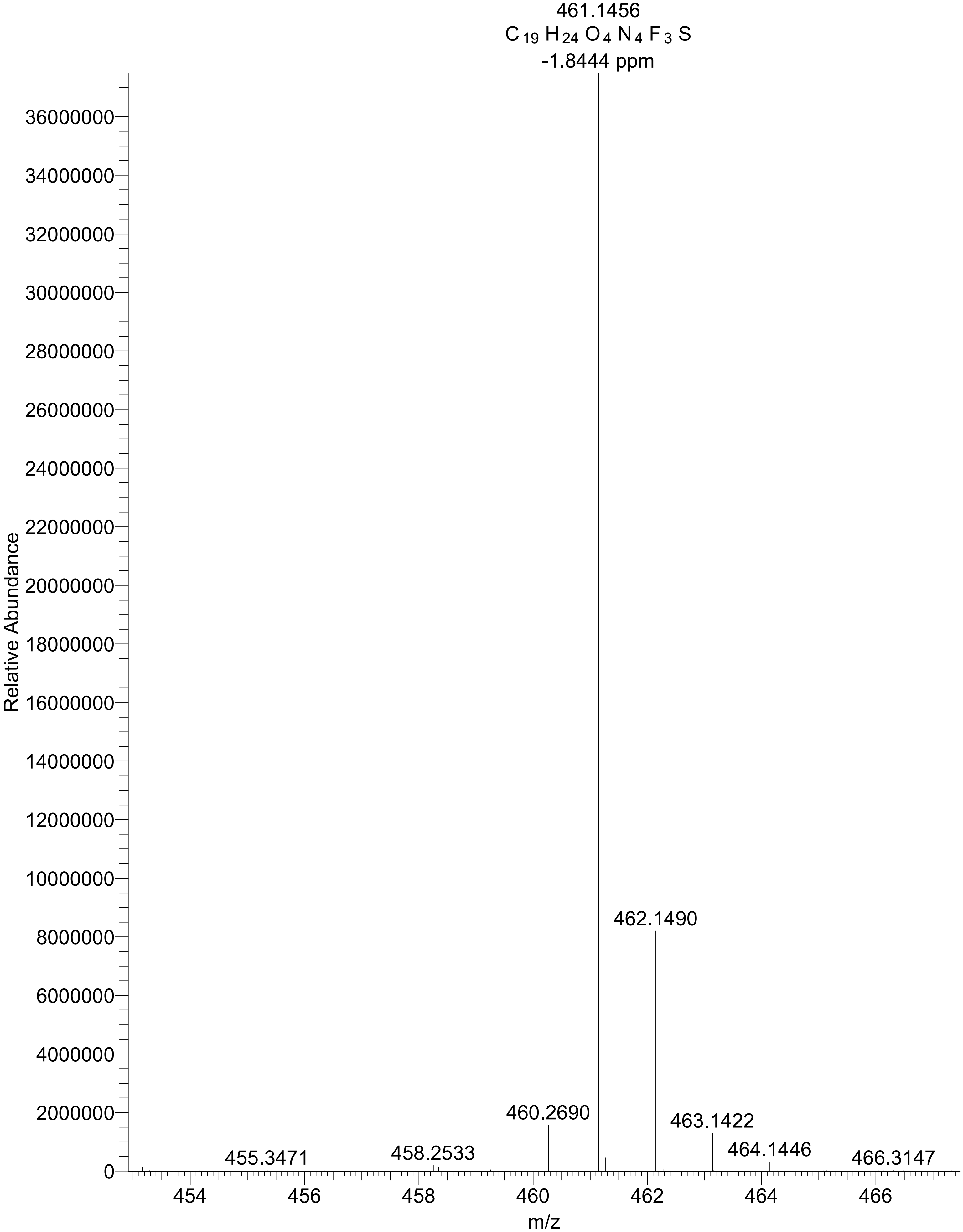

CCC-584-104829-001-048-Pk-1{ATMEDU22023-590943}   IN DMSO-D6
FILE NO. BNM02221223BM120
BRUKER 400 MHz

Sai
Make it better together

**Current Data Parameters**

| | |
|---|---|
| NAME | BNM02221223BM120 |
| EXPNO | 1 |
| PROCNO | 1 |

**F2 - Acquisition Parameters**

| | | |
|---|---|---|
| Date_ | 20231222 | |
| Time | 22.21 | h |
| INSTRUM | Avance Neo | |
| PROBHD | Z163739_0172 ( | |
| PULPROG | zg30 | |
| TD | 32668 | |
| SOLVENT | DMSO | |
| NS | 32 | |
| DS | 2 | |
| SWH | 8196.722 | Hz |
| FIDRES | 0.501820 | Hz |
| AQ | 1.9927480 | sec |
| RG | 101 | |
| DW | 61.000 | usec |
| DE | 13.89 | usec |
| TE | 300.2 | K |
| D1 | 2.00000000 | sec |
| TD0 | 1 | |
| SFO1 | 400.3024719 | MHz |
| NUC1 | 1H | |
| P0 | 2.67 | usec |
| P1 | 8.00 | usec |
| PLW1 | 22.38100052 | W |

**F2 - Processing parameters**

| | | |
|---|---|---|
| SI | 65536 | |
| SF | 400.3000024 | MHz |
| WDW | EM | |
| SSB | 0 | |
| LB | 0.30 | Hz |
| GB | 0 | |
| PC | 1.00 | |

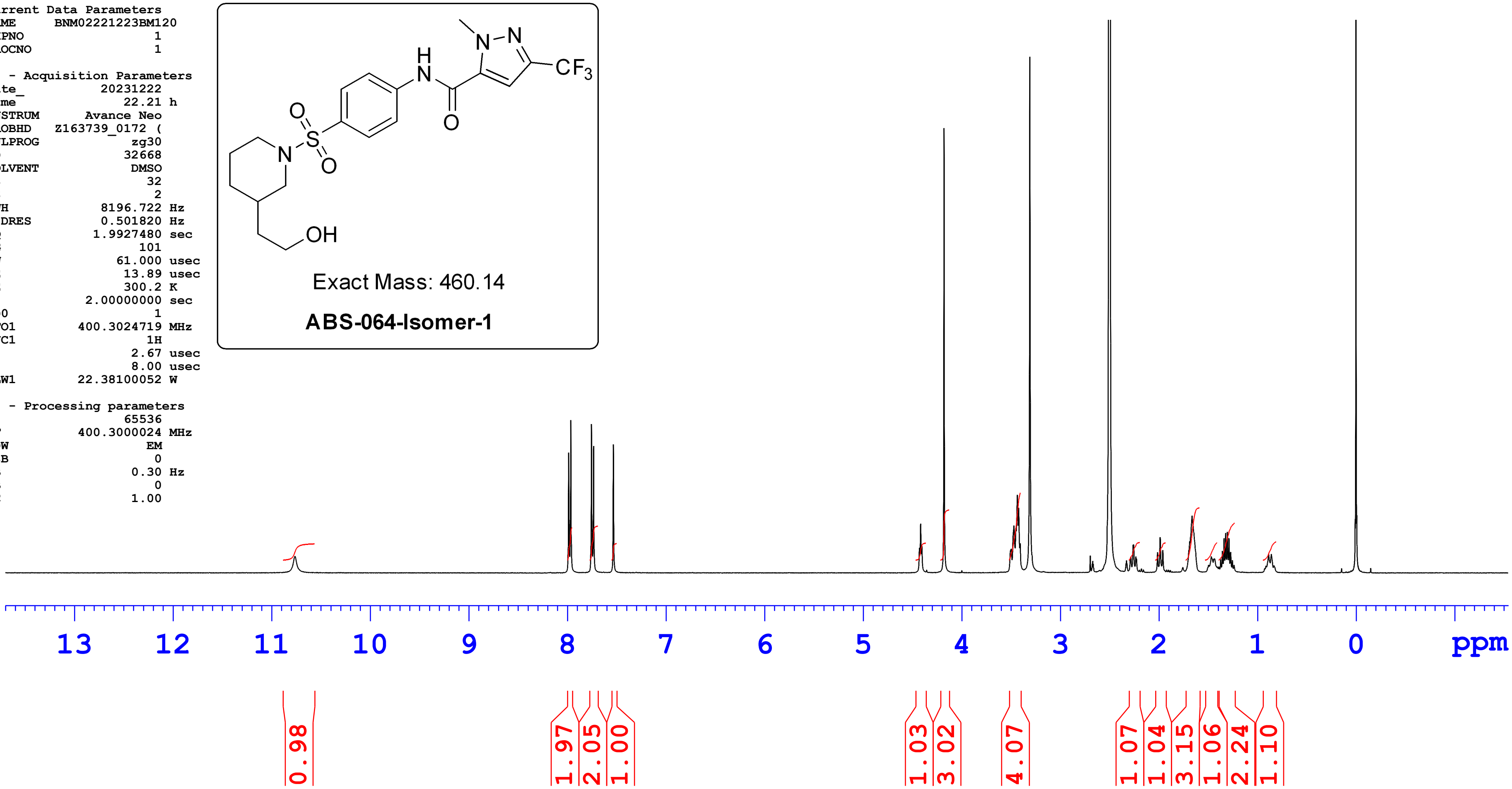

CCC-584-104829-001-048-Pk-1{ATMEDU22025-654212} IN DMSO-d6
C13 EXPT
FILE NO: 171025BM095-654212
BRUKER 400MHZ
AMC-NMR-09

Sai Make it better together

Current Data Parameters

| | |
|---|---|
| NAME | 171025BM095-654212 |
| EXPNO | 13 |
| PROCNO | 1 |

F2 - Acquisition Parameters

| | |
|---|---|
| Date_ | 20251018 |
| Time | 22.15 |
| INSTRUM | Avance |
| PROBHD | Z163739_1187 |
| PULPROG | zgpg30 |
| TD | 65536 |
| SOLVENT | DMSO |
| NS | 5000 |
| DS | 4 |
| SWH | 23809.524 |
| FIDRES | 0.726609 |
| AQ | 1.3762560 |
| RG | 101 |
| DW | 0.000 |
| DE | 6.50 |
| TE | 298.2 |
| D1 | 2.00000000 |
| D11 | 0.03000000 |
| TD0 | 1 |
| SFO1 | 100.6731249 |
| NUC1 | 13C |
| P0 | 2.67 |
| P1 | 8.00 |
| PLW1 | 104.70000000 |
| SFO2 | 400.3316013 |
| NUC2 | 1H |
| CPDPRG2 | waltz65 |
| PCPD2 | 90.00 |
| PLW2 | 24.17200000 |
| PLW12 | 0.19099000 |
| PLW13 | 0.09606600 |

F2 - Processing parameters

| | |
|---|---|
| SI | 32768 |
| SF | 100.6631079 MHz |
| WDW | EM |
| SSB | 0 |
| LB | 2.00 Hz |
| GB | 0 |
| PC | 1.40 |

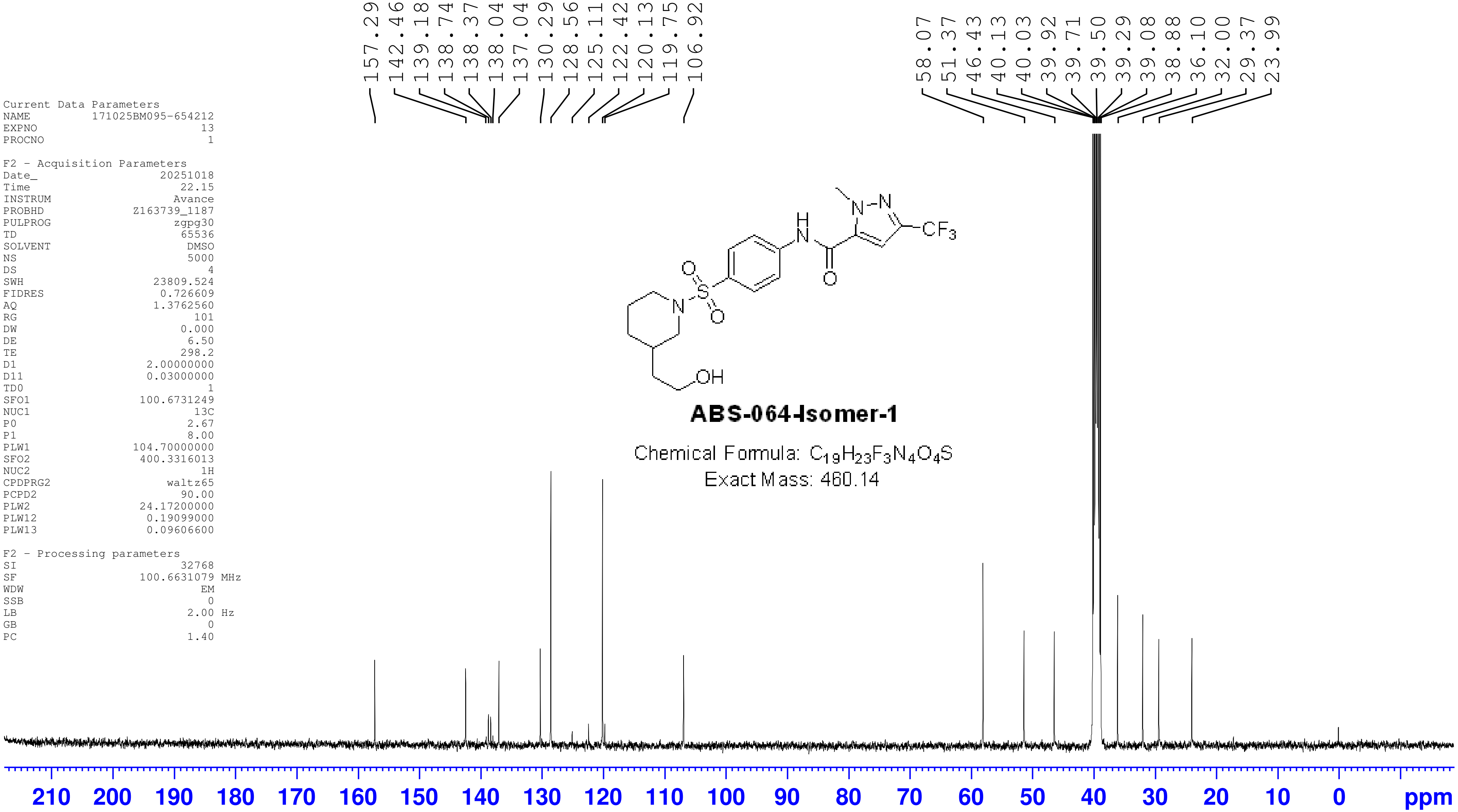

**ABS-064-Isomer-1**

Chemical Formula: $C_{19}H_{23}F_3N_4O_4S$
Exact Mass: 460.14

**SAMPLE ID:CCC-584-104829-001-048-Pk-1**
**TRF NO:ATMEDU22023-590942**
**Vial NO:1:F,4**

**Sai Life Sciences Limited**
**LCMS REPORT**

**22-Dec-2023;21:24:08**
**Instrument ID:AMC-LCMS-16**

22122023_148A

3: Diode Array
Range: 9.9e+1

| Time | Height | Area | Area% |
| --- | --- | --- | --- |
| 1.91 | 111612 | 2009.88 | 0.14 |
| 1.98 | 431475 | 5808.37 | 0.39 |
| 2.07 | 202586 | 2437.84 | 0.17 |
| 2.14 | 98861864 | 1463027.38 | 99.17 |
| 2.27 | 164302 | 2050.94 | 0.14 |

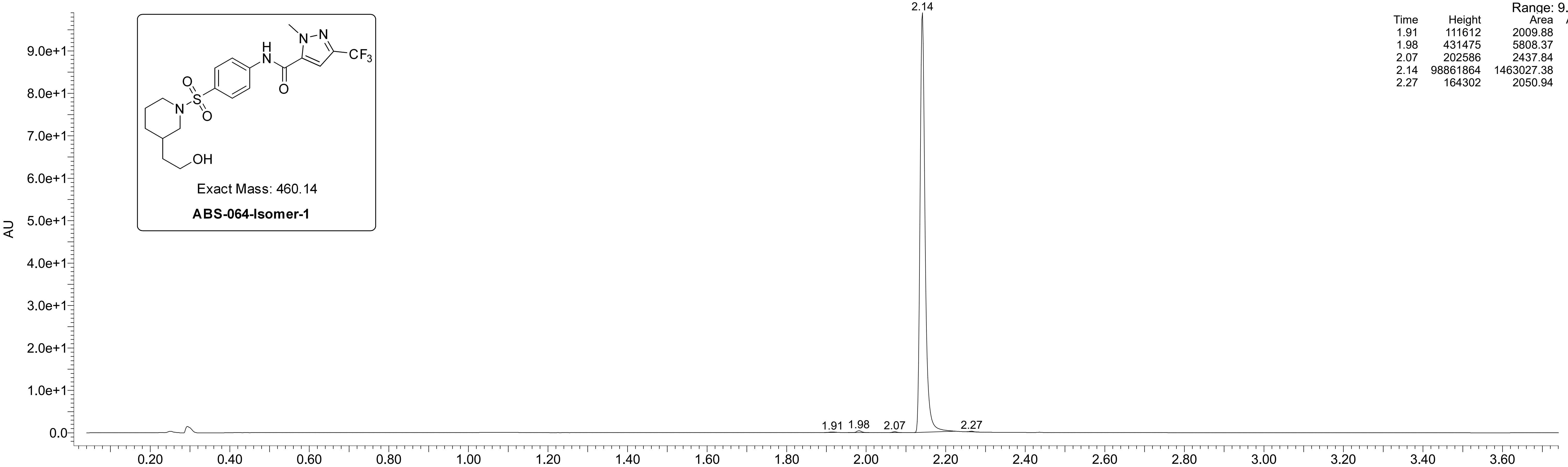

22122023_148A

1: Scan ES+
TIC
2.15e8

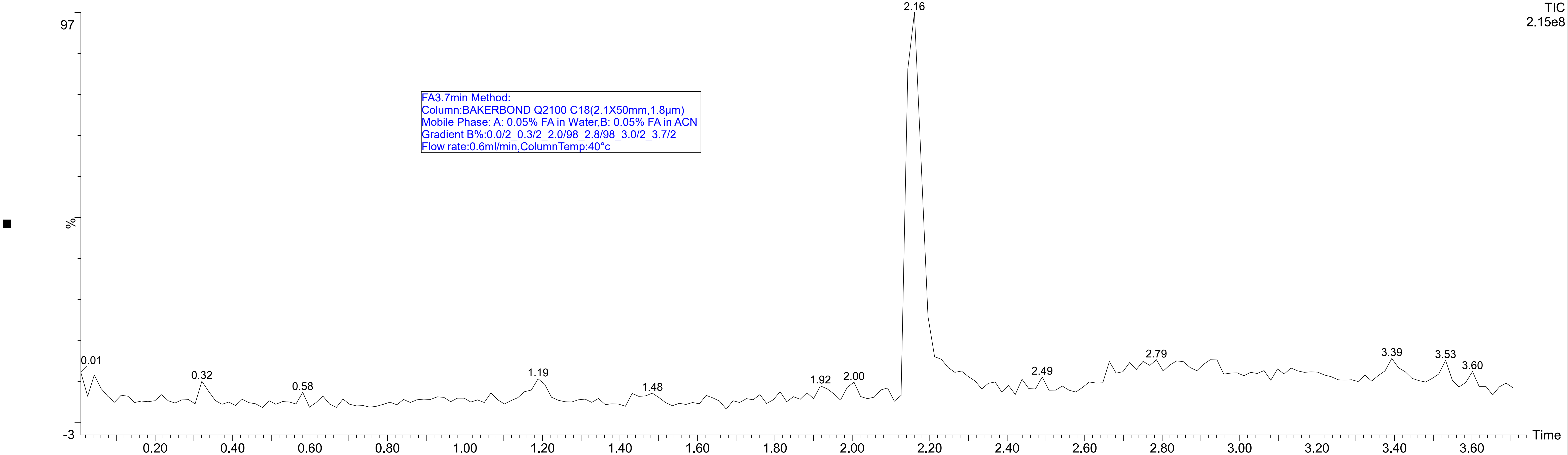

FA3.7min Method:
Column:BAKERBOND Q2100 C18(2.1X50mm,1.8µm)
Mobile Phase: A: 0.05% FA in Water,B: 0.05% FA in ACN
Gradient B%:0.0/2_0.3/2_2.0/98_2.8/98_3.0/2_3.7/2
Flow rate:0.6ml/min,ColumnTemp:40°c

**SAMPLE ID:CCC-584-104829-001-048-Pk-1**
**TRF NO:ATMEDU22023-590942**
**Vial NO:1:F,4**

**Sai Life Sciences Limited**
**LCMS REPORT**

**Date of Analysis:22-Dec-2023;21:24:08**
**Instrument ID:AMC-LCMS-16**

22122023_148A 126 (2.178)

1: Scan ES+
7.99e7

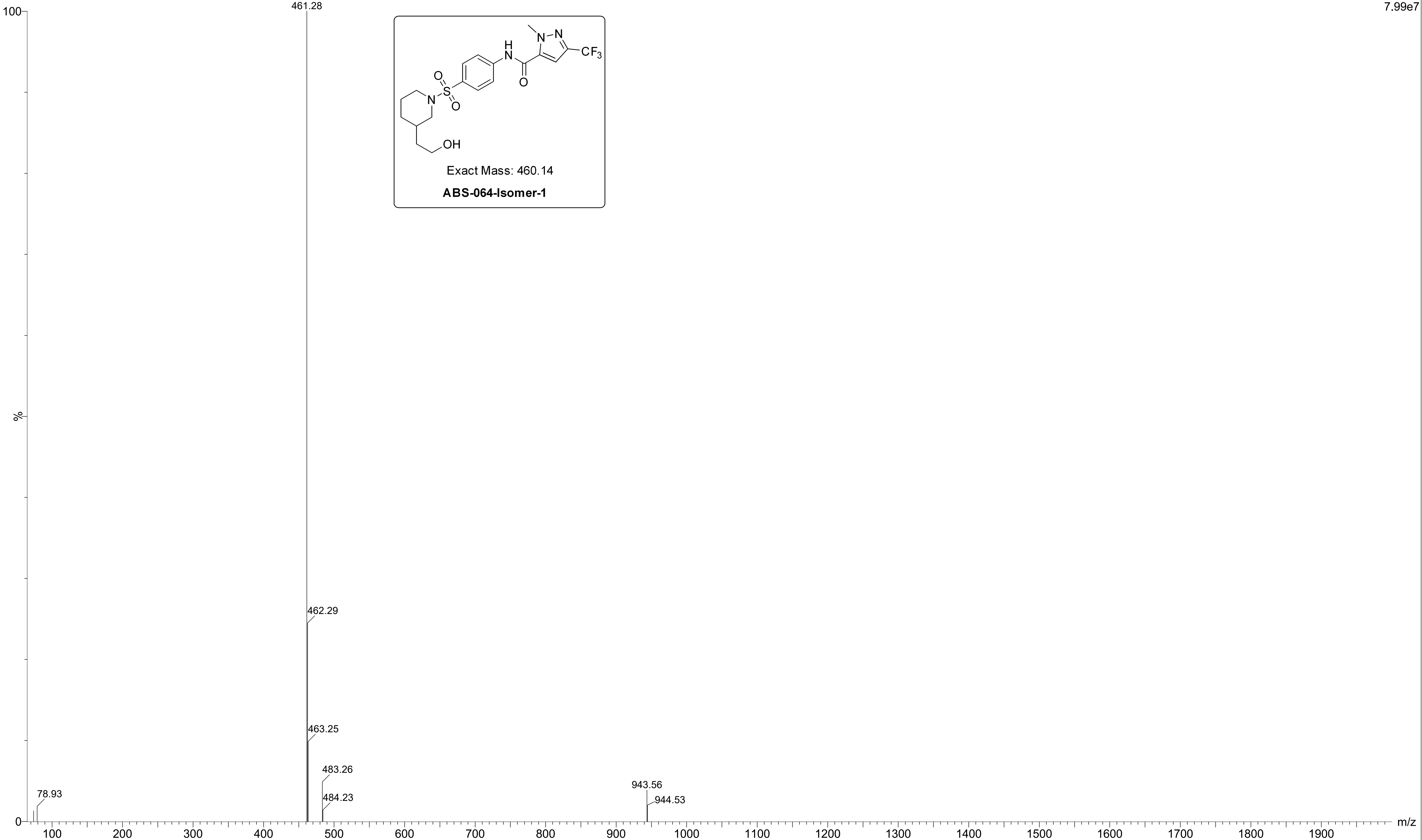

Exact Mass: 460.14

**ABS-064-Isomer-1**

**SAMPLE ID:CCC-584-104829-001-048-Pk-1**
**TRF NO:ATMEDU22023-590942**
**Vial NO:1:F,4**

**Sai Life Sciences Limited**
**LCMS REPORT**

**Date of Analysis:22-Dec-2023;21:24:08**
**Instrument ID:AMC-LCMS-16**

22122023_148A 126 (2.178)

1: Scan ES+
7.99e7

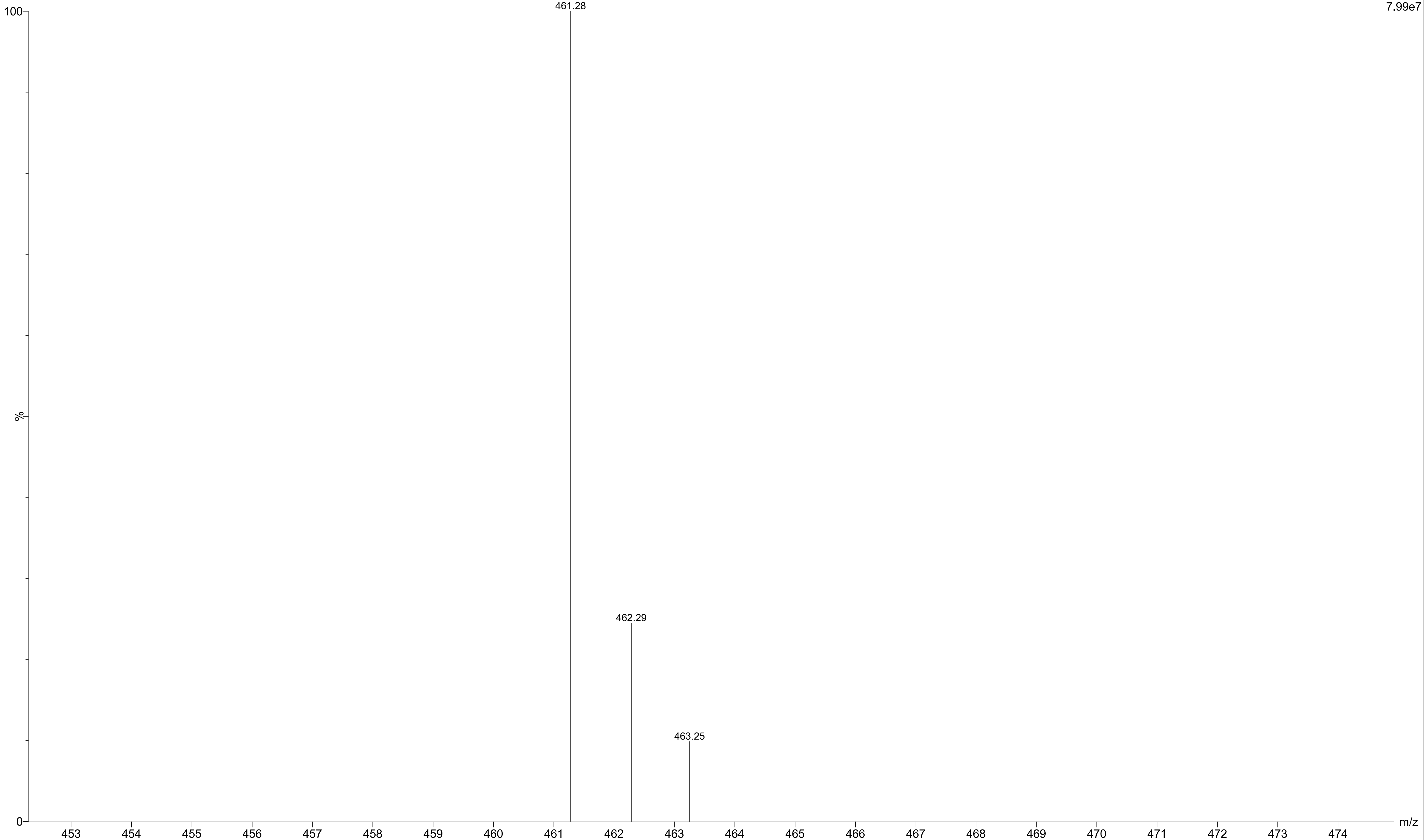

### SAILIFE SCIENCE LTD
### HPLC REPORT

| | | | |
|---|---|---|---|
| Sample Name: | CCC-584-104829-001-048-Pk-1 | Acquired By: | MCAnalyst |
| Sample Type: | ATR | Sample Set Name: | 22DEC |
| Vial: | 1:C,8 | Acq. Method Set: | BAKERBOND_11M_TFA_MTH |
| Injection #: | 1 | Processing Method: | 001 |
| Injection Volume: | 1.50 ul | Channel Name: | PDA Max Plot 210.0 - 400.0 |
| Run Time: | 11.0 Minutes | Proc. Chnl. Descr.: | PDA Spectrum PDA MaxPlot (190.0 |
| TRF No: | ATMEDU22023-590940 | | |
| Date Acquired: | 22-12-2023 22:23:16 IST | | |
| Date Processed: | 22-12-2023 22:34:51 IST | | |

Column: BAKERBOND 1.8um C18,100 mm X 2.1 mm
Mobile Phase A: 0.05% TFA in Water
Mobile Phase B: 0.05% TFA in Acetonitrile
Colum Temperature: 50°C
Flow Rate: 0.5 mL/ min
Gradient: 0/5, 1/5, 6/90, 8.5/90, 8.8/5, 11/5
Diluent: ACN : Water
Instrument ID: AMC-UPLC-05

**Auto-Scaled Chromatogram**

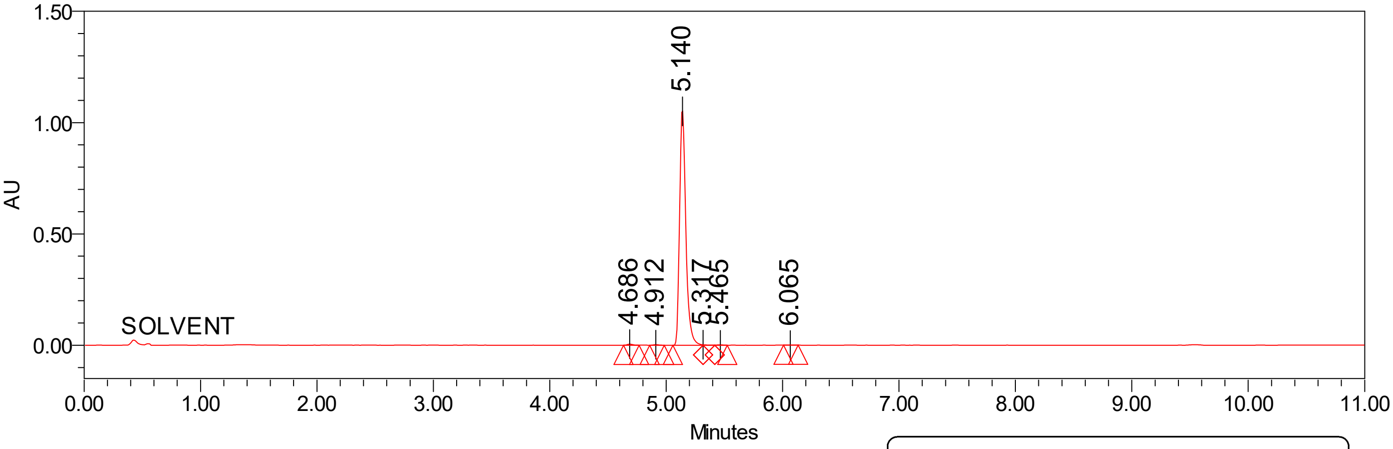

Peak Results

| | Name | RT | Area | % Area |
|---|---|---|---|---|
| 1 | | 4.686 | 15736 | 0.39 |
| 2 | | 4.912 | 7846 | 0.20 |
| 3 | | 5.140 | 3980307 | 99.12 |
| 4 | | 5.317 | 4603 | 0.11 |
| 5 | | 5.465 | 5134 | 0.13 |
| 6 | | 6.065 | 2054 | 0.05 |

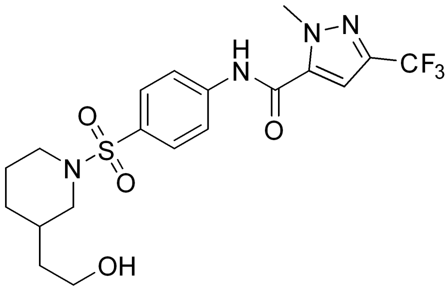

Exact Mass: 460.14

**ABS-064-Isomer-1**

**D:\2023\HPLC-05\DATA\DEC-2023\22122023 A17.lcd**

**Acquired by : GPS**
**Sample Name : CCC-584-104829-001-048-Pk-1**
**Sample ID : ATMEDU22023-590941**
**Vail # : 34**
**Injection Volume : 10 uL**
**Data File Name : 22122023 A17.lcd**
**Method File Name : met-B.lcm**
**Report File Name : Default.lcr**
**Data Acquired : 12/22/2023 11:59:16 PM**
**Description : COLUMN :CHIRALPAK IG (250X4.6mm,5µm)**
**M.P-A : MEOH (100%)**
**A : 100**
**Flow : 1.0 ML/MIN**
**COLUMN ID:M-ARD-CAL/OLD-010**
**PUR REF:562864**

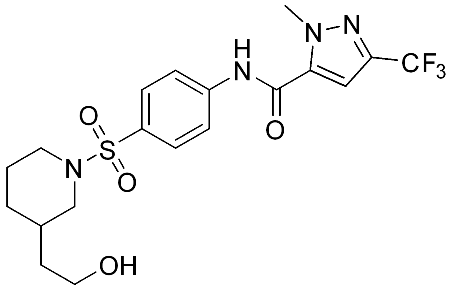

Exact Mass: 460.14

**ABS-064-Isomer-1**

**CCC-584-104829-001-048-Pk-1 D:\2023\HPLC-05\DATA\DEC-2023\22122023 A17.lcd**

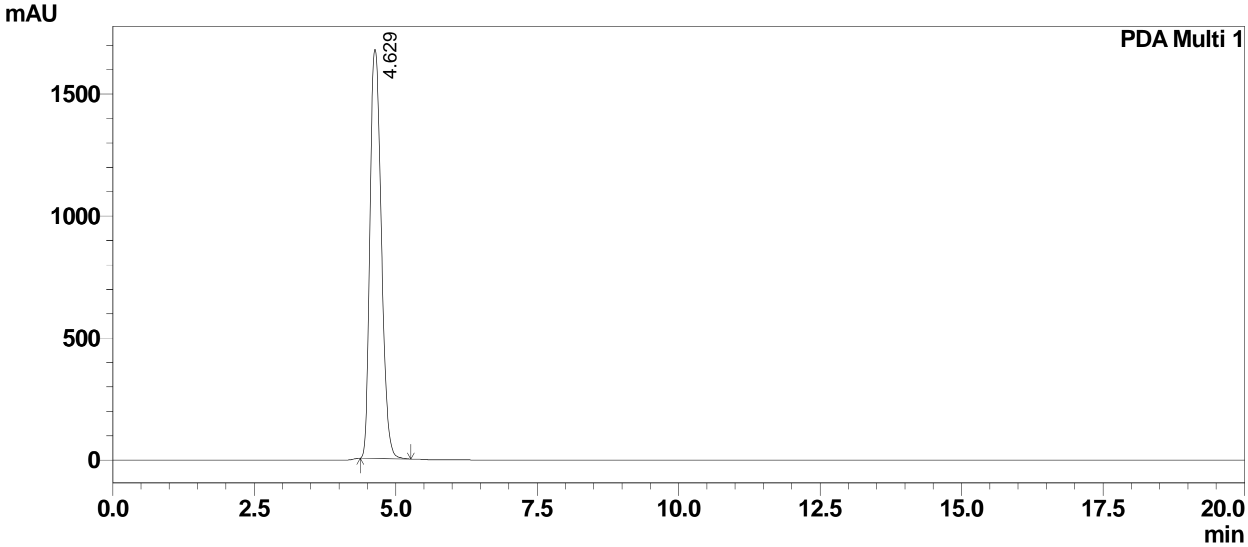

1 PDA Multi 1/280nm 4nm

**PeakTable**

**PDA Ch1 280nm 4nm**

| Peak# | Ret. Time | Area | Height | Area % |
| --- | --- | --- | --- | --- |
| 1 | 4.629 | 23413319 | 1676337 | 100.000 |
| Total | | 23413319 | 1676337 | 100.000 |

CCC-584-104829-001-048-Pk-1 #820-853 RT: 1.40-1.46 AV: 9 NL: 2.14E8
T: FTMS + c ESI Full ms [100.0000-800.0000]

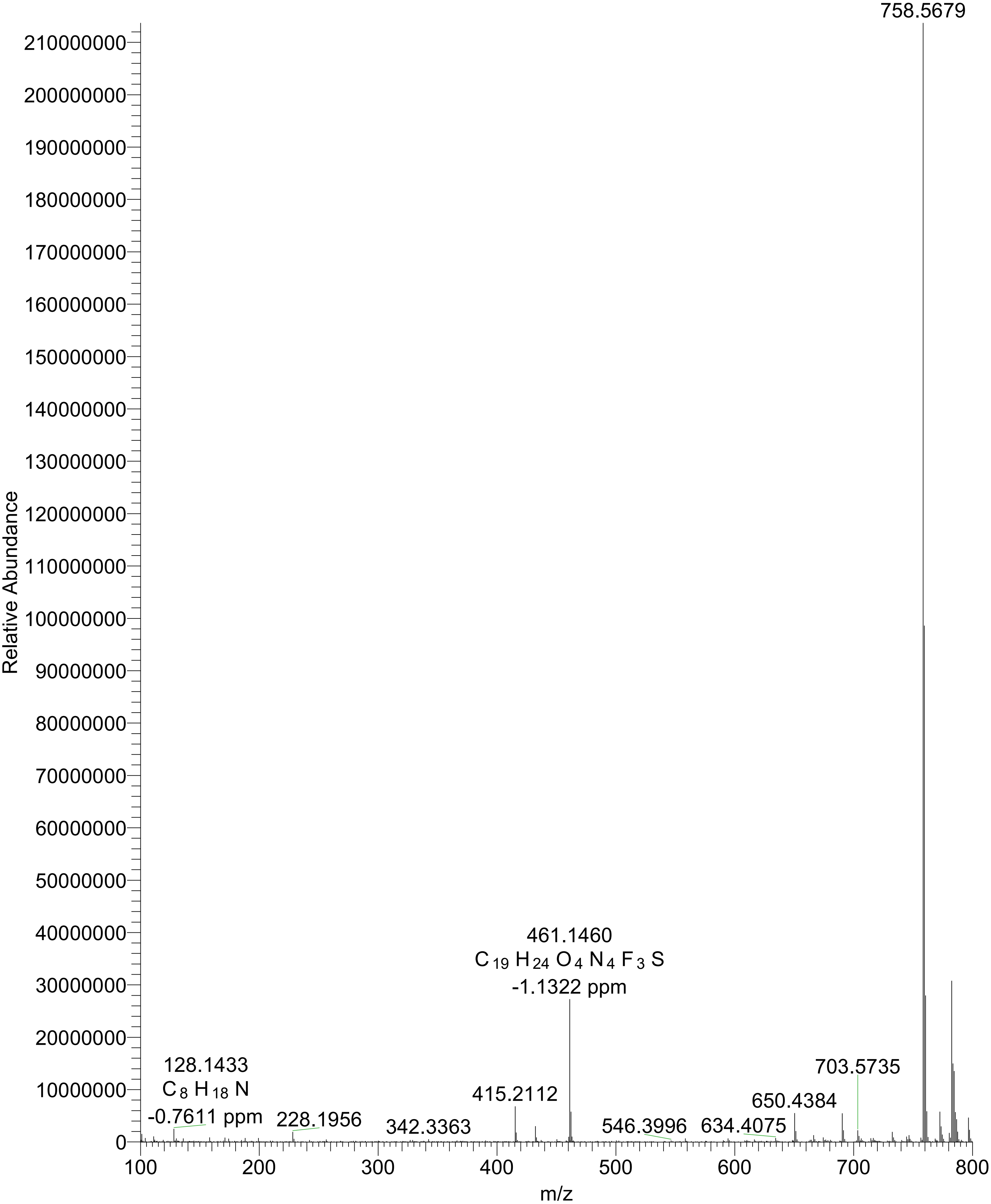

CCC-584-104829-001-048-Pk-1 #820-853 RT: 1.40-1.46 AV: 9 NL: 2.72E7
T: FTMS + c ESI Full ms [100.0000-800.0000]

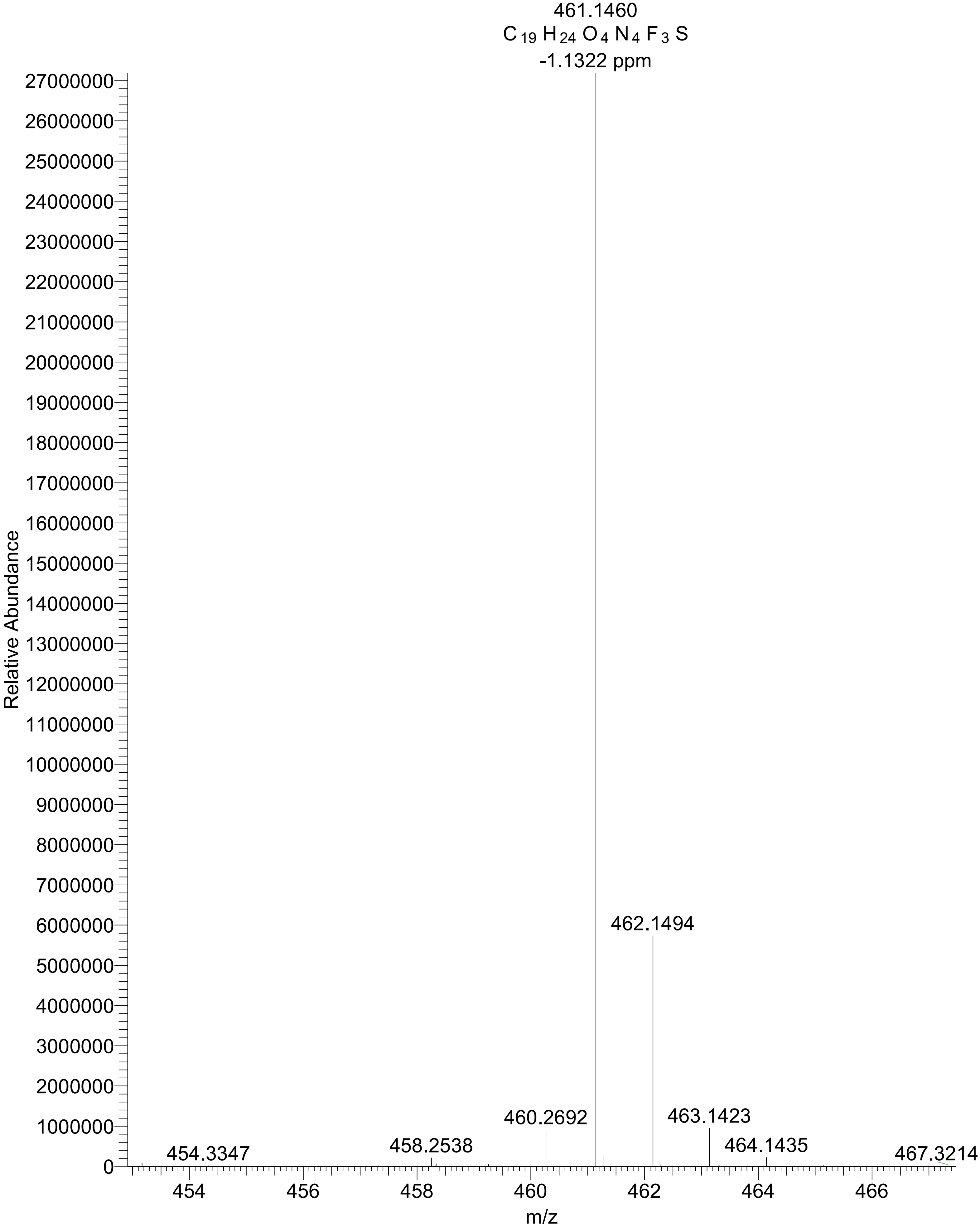

105604-001-042{ATMEDU22023-420434}
1H DMSO-D6
10-10-2023(002)

Sai Make it better together

**Current Data Parameters**

| | |
|---|---|
| NAME | 420434 |
| EXPNO | 1 |
| PROCNO | 1 |

**F2 - Acquisition Parameters**

| | | |
|---|---|---|
| Date_ | 20231010 | |
| Time | 11.47 | h |
| INSTRUM | Avance Neo Nanobay 400MHz | |
| PROBHD | Z163739_0392 ( | |
| PULPROG | zg30 | |
| TD | 65536 | |
| SOLVENT | DMSO | |
| NS | 32 | |
| DS | 0 | |
| SWH | 8620.689 | Hz |
| FIDRES | 0.263083 | Hz |
| AQ | 3.8010881 | sec |
| RG | 101 | |
| DW | 58.000 | usec |
| DE | 13.14 | usec |
| TE | 295.9 | K |
| D1 | 1.00000000 | sec |
| TD0 | 1 | |
| SFO1 | 400.3024719 | MHz |
| NUC1 | 1H | |
| P0 | 2.67 | usec |
| P1 | 8.00 | usec |
| PLW1 | 23.41300011 | W |

**F2 - Processing parameters**

| | | |
|---|---|---|
| SI | 65536 | |
| SF | 400.3000016 | MHz |
| WDW | EM | |
| SSB | 0 | |
| LB | 0.30 | Hz |
| GB | 0 | |
| PC | 1.00 | |

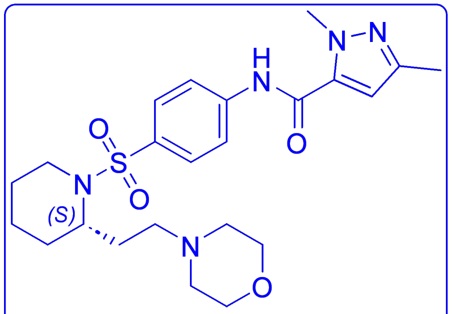

**ABS-003**

Chemical Formula: $C_{23}H_{33}N_5O_4S$
Exact Mass: 475.23

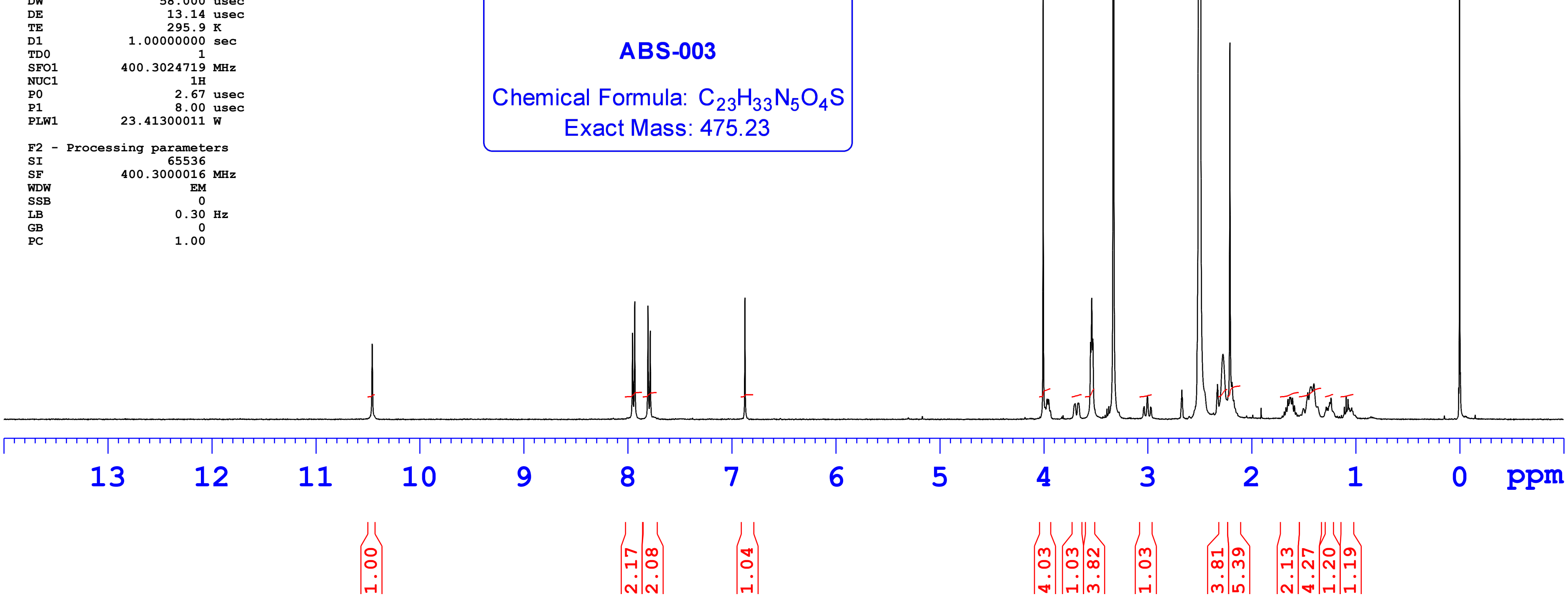

CCC-853-108710-001-017{ATMEDU22025-747715}
13C IN DMSO-d6
FILE NO 171125BM105
BRUKER 400MHz
AMC-NMR-009

Sai
Make it better together

| Current Data Parameters | |
|---|---|
| NAME | 171125BM105-747715 |
| EXPNO | 10 |
| PROCNO | 1 |

| F2 - Acquisition Parameters | | |
|---|---|---|
| Date_ | 20251118 | |
| Time | 5.17 | h |
| INSTRUM | Avance | |
| PROBHD | Z163739_1187 | |
| PULPROG | zgpg30 | |
| TD | 65536 | |
| SOLVENT | DMSO | |
| NS | 1500 | |
| DS | 4 | |
| SWH | 23809.524 | Hz |
| FIDRES | 0.726609 | Hz |
| AQ | 1.3762560 | sec |
| RG | 101 | |
| DW | 21.000 | usec |
| DE | 6.50 | usec |
| TE | 298.2 | K |
| D1 | 2.00000000 | sec |
| D11 | 0.03000000 | sec |
| TD0 | 1 | |
| SFO1 | 100.6731249 | MHz |
| NUC1 | 13C | |
| P0 | 2.67 | usec |
| P1 | 8.00 | usec |
| PLW1 | 104.70000000 | W |
| SFO2 | 400.3316013 | MHz |
| NUC2 | 1H | |
| CPDPRG2 | waltz65 | |
| PCPD2 | 90.00 | usec |
| PLW2 | 24.17200000 | W |
| PLW12 | 0.19099000 | W |
| PLW13 | 0.09606600 | W |

| F2 - Processing parameters | | |
|---|---|---|
| SI | 32768 | |
| SF | 100.6631094 | MHz |
| WDW | EM | |
| SSB | 0 | |
| LB | 1.00 | Hz |
| GB | 0 | |
| PC | 1.40 | |

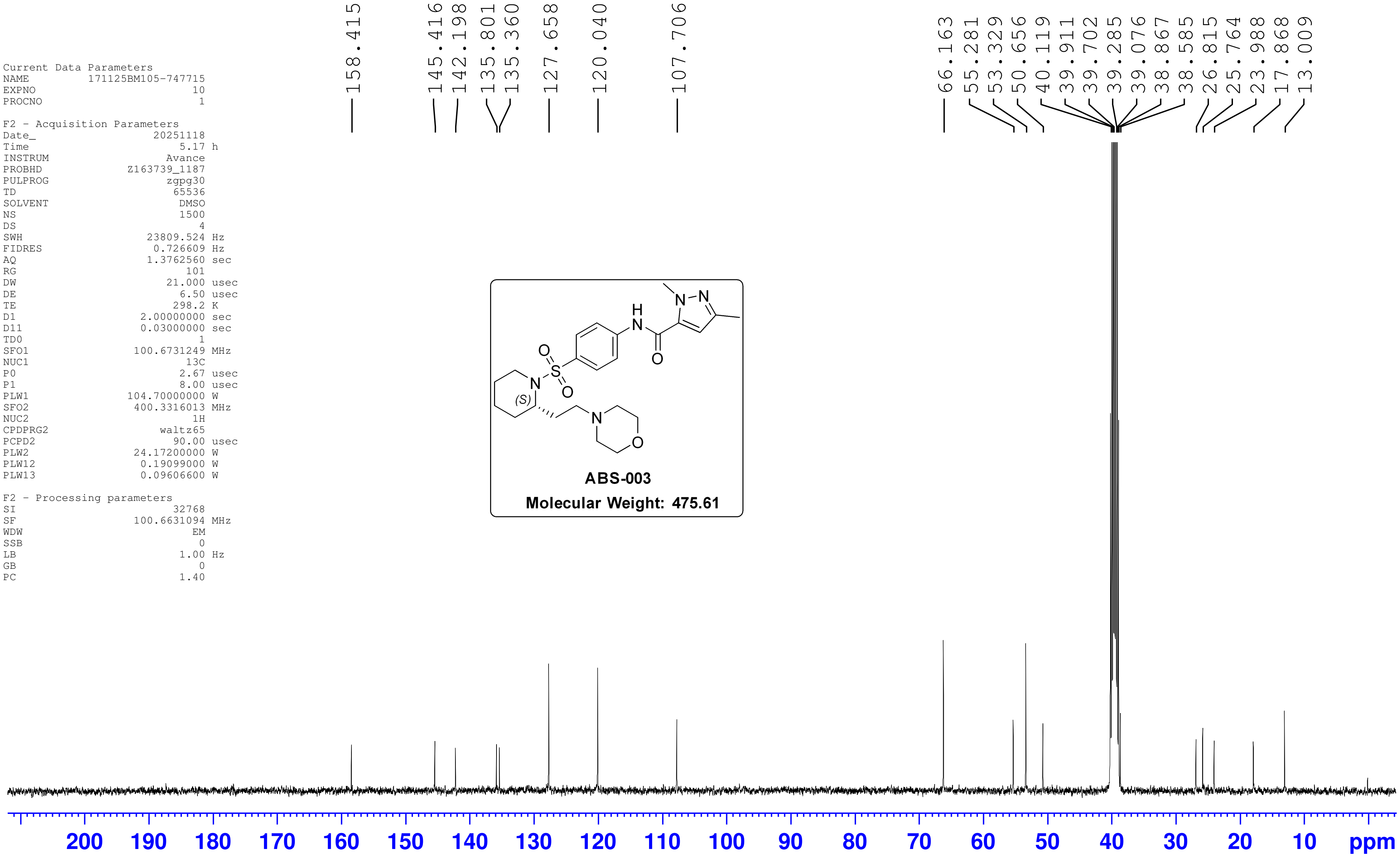

09102023_152A Sm (Mn, 3x3)

3: Diode Array
Range: 3.0e+1

| Time | Height | Area | Area% |
| --- | --- | --- | --- |
| 1.12 | 29789560 | 1018935.25 | 98.44 |
| 1.26 | 478709 | 16188.94 | 1.56 |

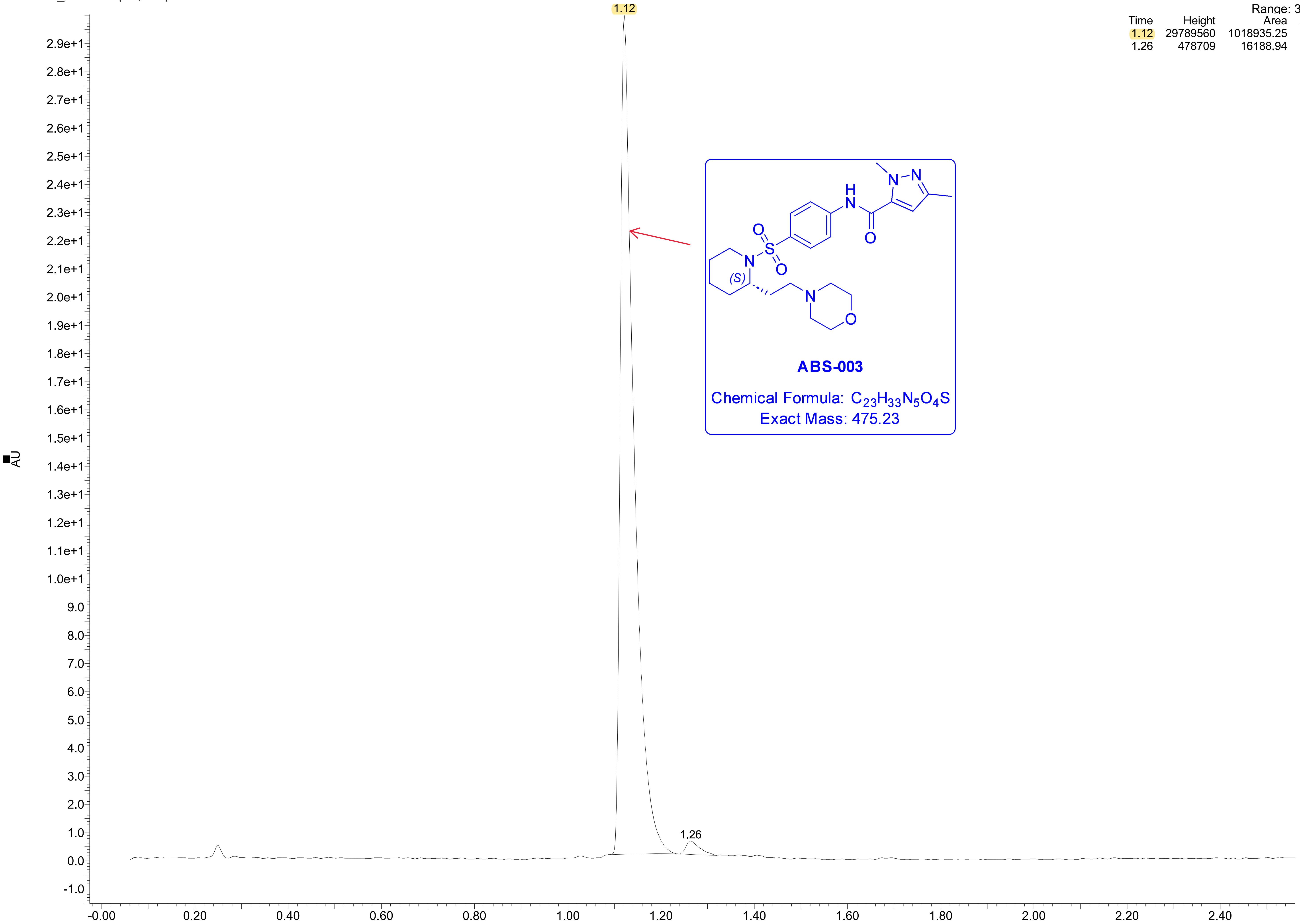

09102023_152A

1: Scan ES+
TIC
8.14e7

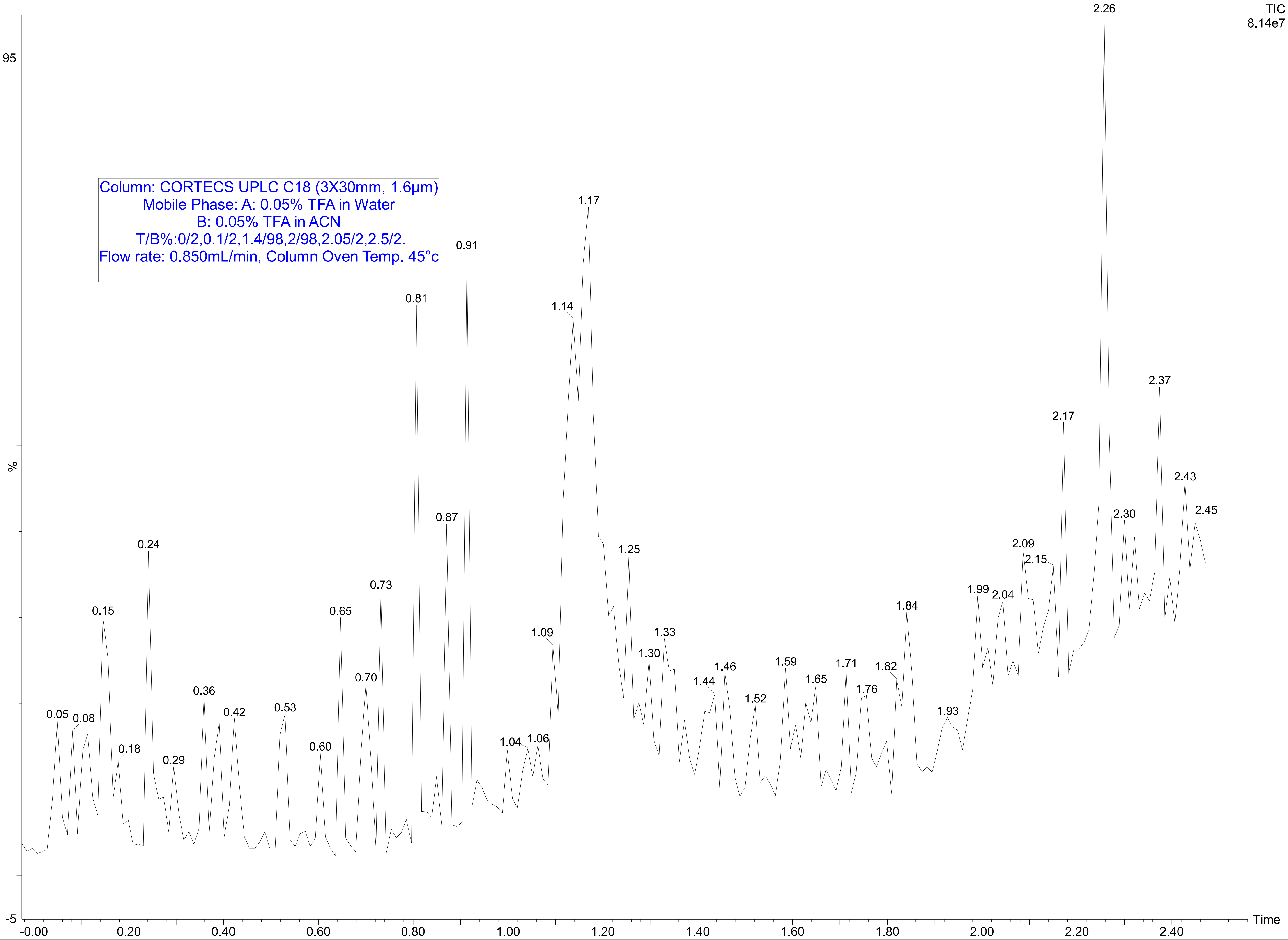

Column: CORTECS UPLC C18 (3X30mm, 1.6µm)
Mobile Phase: A: 0.05% TFA in Water
B: 0.05% TFA in ACN
T/B%:0/2,0.1/2,1.4/98,2/98,2.05/2,2.5/2.
Flow rate: 0.850mL/min, Column Oven Temp. 45°c

09102023_152A 122 (1.295)

1: Scan ES+
6.33e6

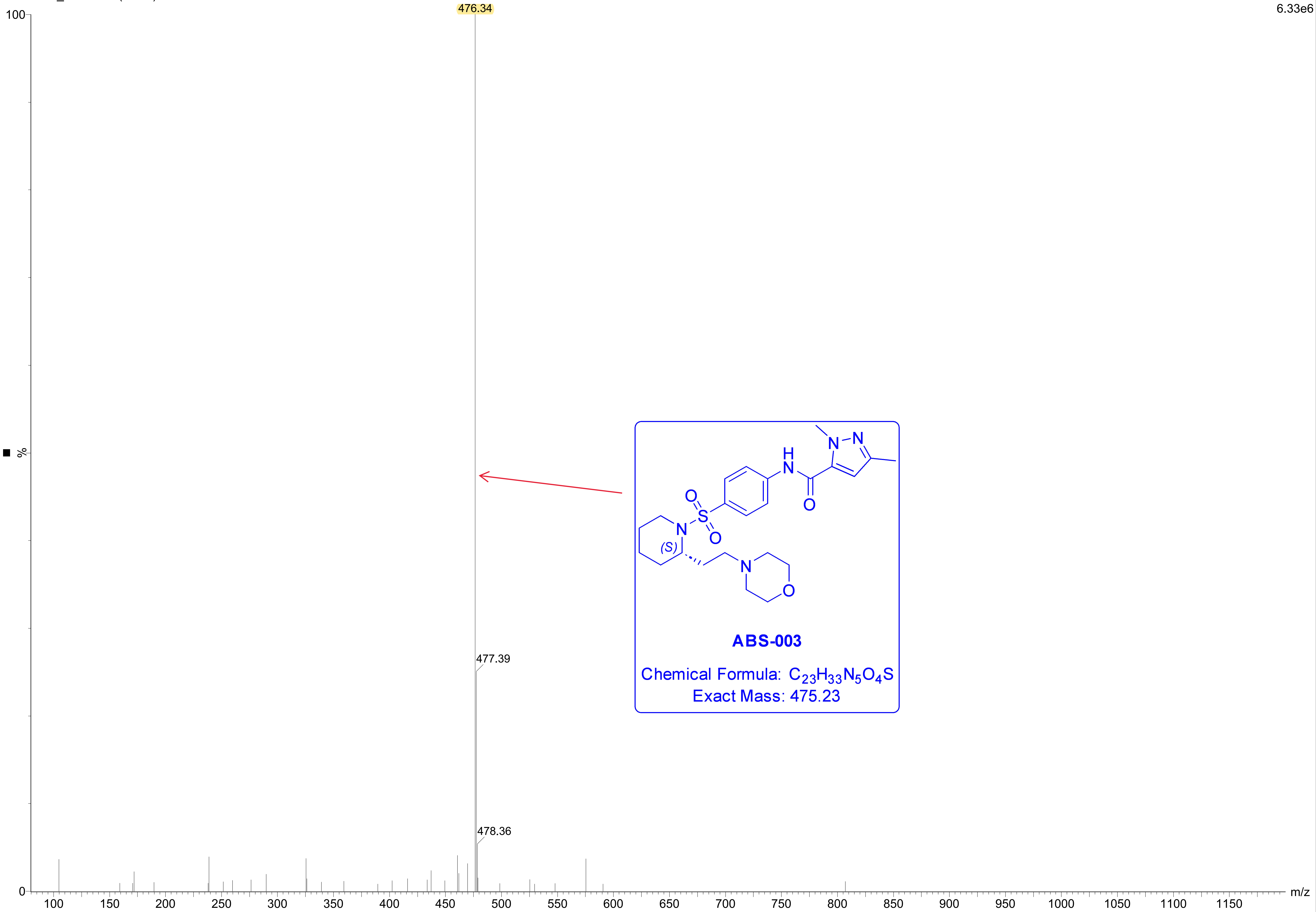

09102023_152A 109 (1.157)

1: Scan ES+
2.47e7

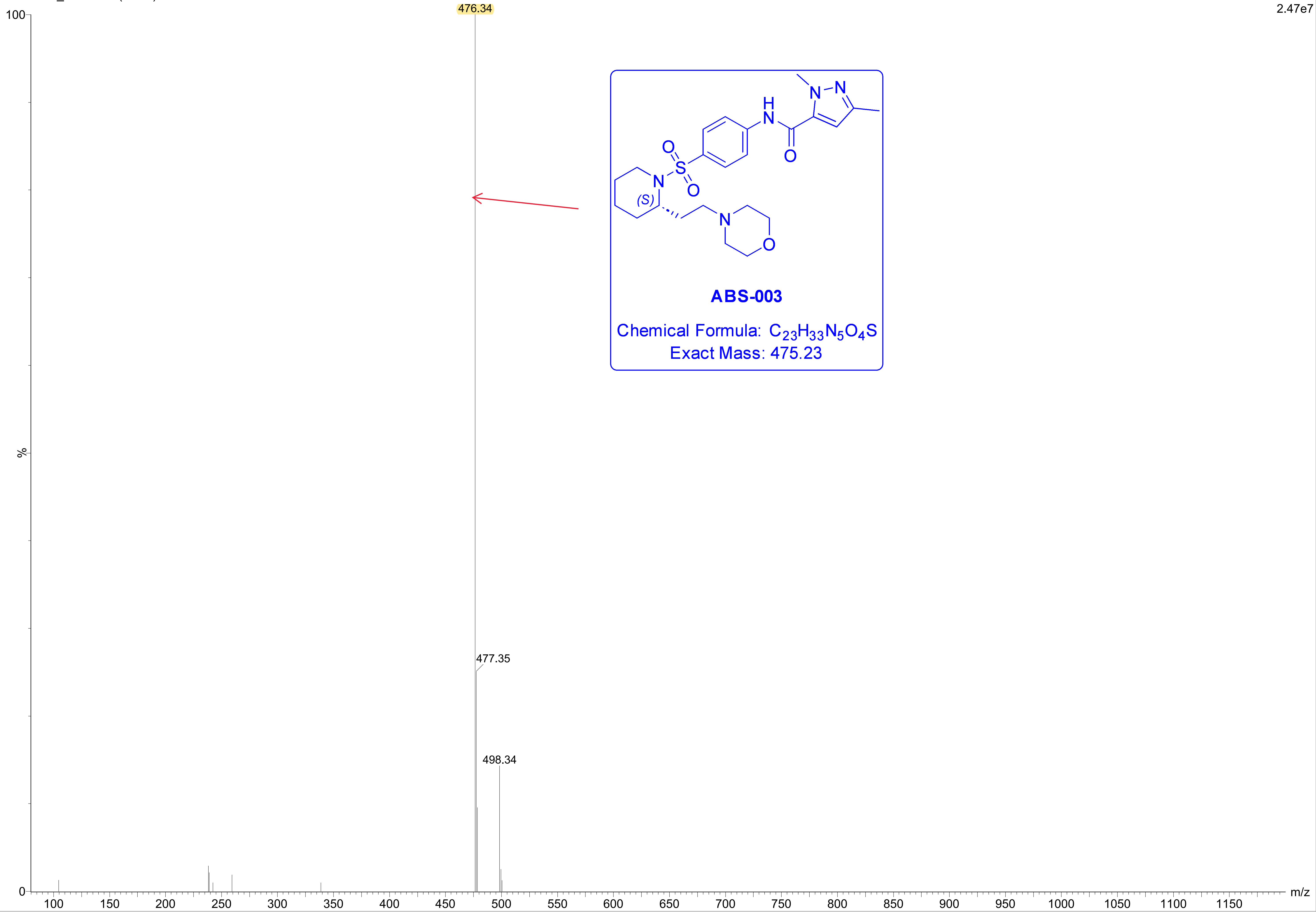

### HPLC REPORT

Sai Make it better together

#### Sample Information

Acquired by : Admin
Date Acquired : 10-10-2023 10:08:12
Sample Name : ATR
Sample ID : 105604-001-042
Data File : 027.lcd
Method File :ABC_X bridge_18 min_current_A.lcm
AR number :ATMEDU22023-420432

Method:- HPLC_X-Bridge ( Amm Bicarbonate)
Column : X-Bridge C18 (4.6*150) mm 5u
Mobile Phase: A - 5 mM Ammonium bicarbonate in water
B - Acetonitrile
Flow Rate: 1.0 mL/minute
Gradient program: Time(min)/ B Conc. : 0.01/05, 1.00/05, 8.00/100, 12.00/100, 14.00/05, 18.00/5.

#### Chromatogram

ATR D:\AMC-HPLC-15\DATA\2023\OCTOBER\10\Sample\027.lcd

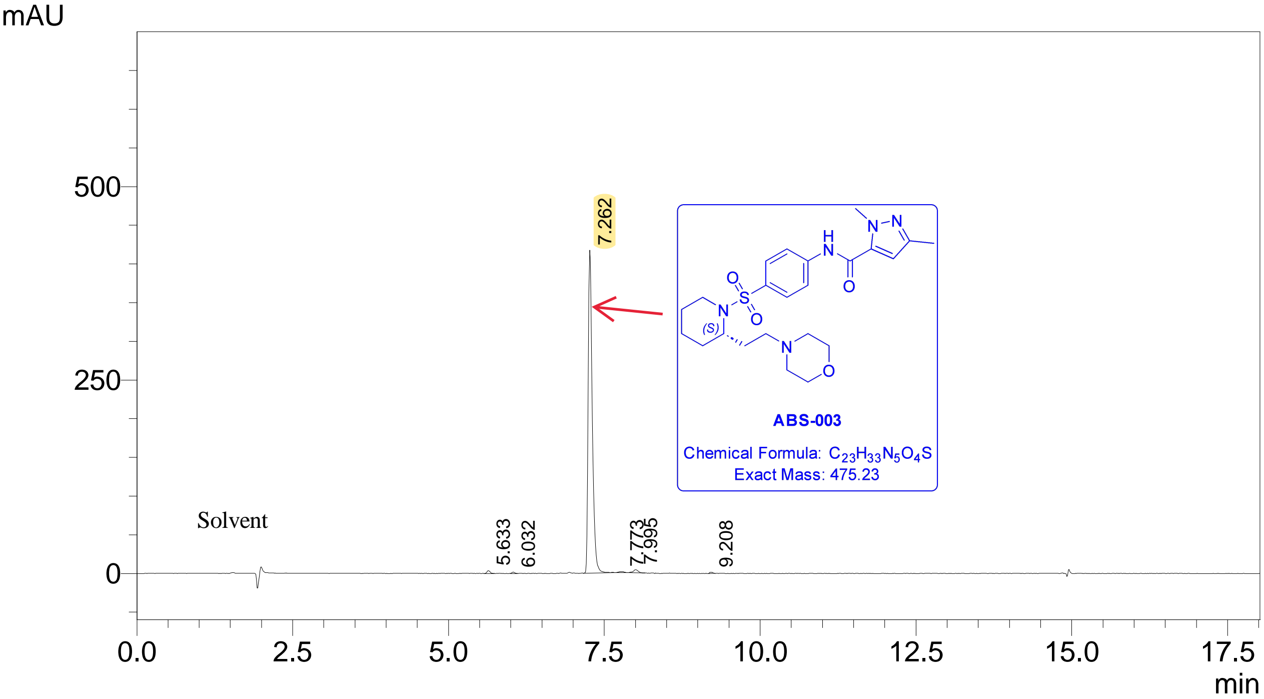

1 PDA Multi 1 / 210nm - 400nm 4nm

#### PeakTable

PDA Ch1 210nm - 400nm 4nm

| Peak# | Ret. Time | Area | Area % | Peak Purity Index |
| --- | --- | --- | --- | --- |
| 1 | 5.633 | 12930 | 0.672 | 0.99729 |
| 2 | 6.032 | 5952 | 0.309 | 0.98075 |
| 3 | 7.262 | 1869414 | 97.124 | 1.00000 |
| 4 | 7.773 | 7912 | 0.411 | 0.98563 |
| 5 | 7.995 | 23318 | 1.211 | 0.99975 |
| 6 | 9.208 | 5246 | 0.273 | Cannot be calculated |
| Total | | 1924771 | 100.000 | |

#### Sample Information

**Nov-2025 - 2-21/2-455 - 12112025_N35.lcd**

**Acquired by : SK**
**Sample Name : CCC-853-108710-001-017**
**Sample ID : ATMEDU22025-732776**
**Vail # : 61**
**Injection Volume : 15 uL**
**Data File Name : 12112025_N35.lcd**
**Method File Name : CHIRAL A-B 50-50%_3ml .MTH.lcm**
**Report File Name : DP--ETOH-PDA .lsr**
**Data Acquired : 11/13/2025 5:32:37 AM**
**Instrument I D : AMC HPLC - 23**
**Description : COLUMN : CHIRALPAK-IK (250*4.6mm,5µm)**
**M.P-A : n-HEXANE**
**M.P-B : ETOH: MEOH (50:50)**
**AB : 50/50**
**Flow : 1.0 ML/MIN**
**PDA : IK_038**
**Purity REF : 420707**

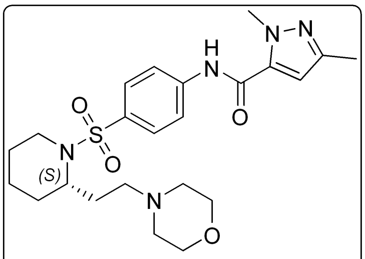

**ABS-003**
**Molecular Weight: 475.61**

#### Chromatogram

**CCC-853-108710-001-017 Nov-2025 - 2-21/2-455 - 12112025_N35.lcd**

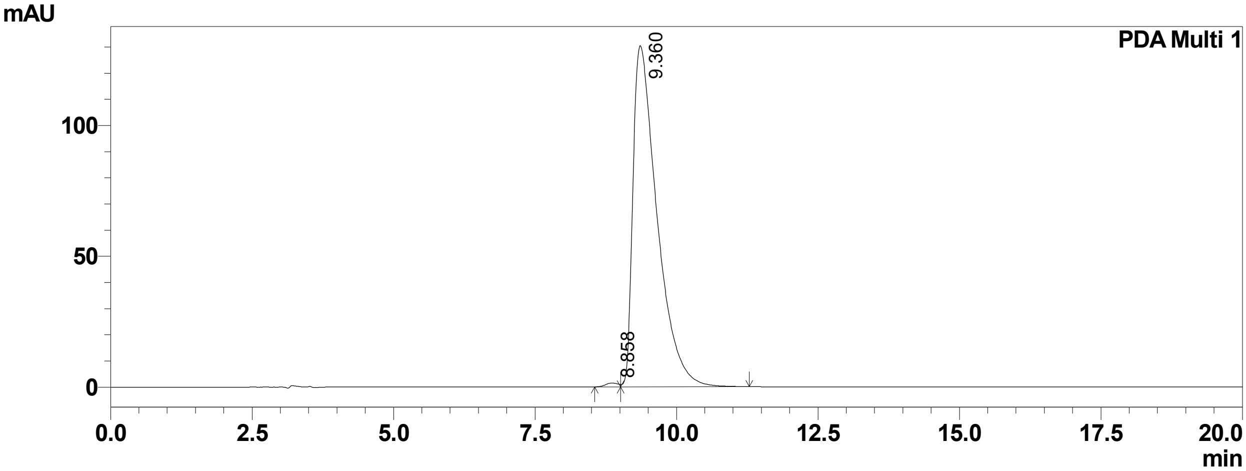

1 PDA Multi 1/285nm,4nm

#### Peak Table

**PeakTable**

**PDA Ch1 285nm**

| Peak# | Ret. Time | Area | Height | Area % |
| --- | --- | --- | --- | --- |
| 1 | 8.858 | 22442 | 1440 | 0.578 |
| 2 | 9.360 | 3860865 | 130332 | 99.422 |
| Total | | 3883307 | 131772 | 100.000 |

CCC-853-108710-001-017 #491 RT: 2.64 AV: 1 SM: 11G NL: 2.04E8
T: FTMS + p ESI Full ms [400.0000-700.0000]

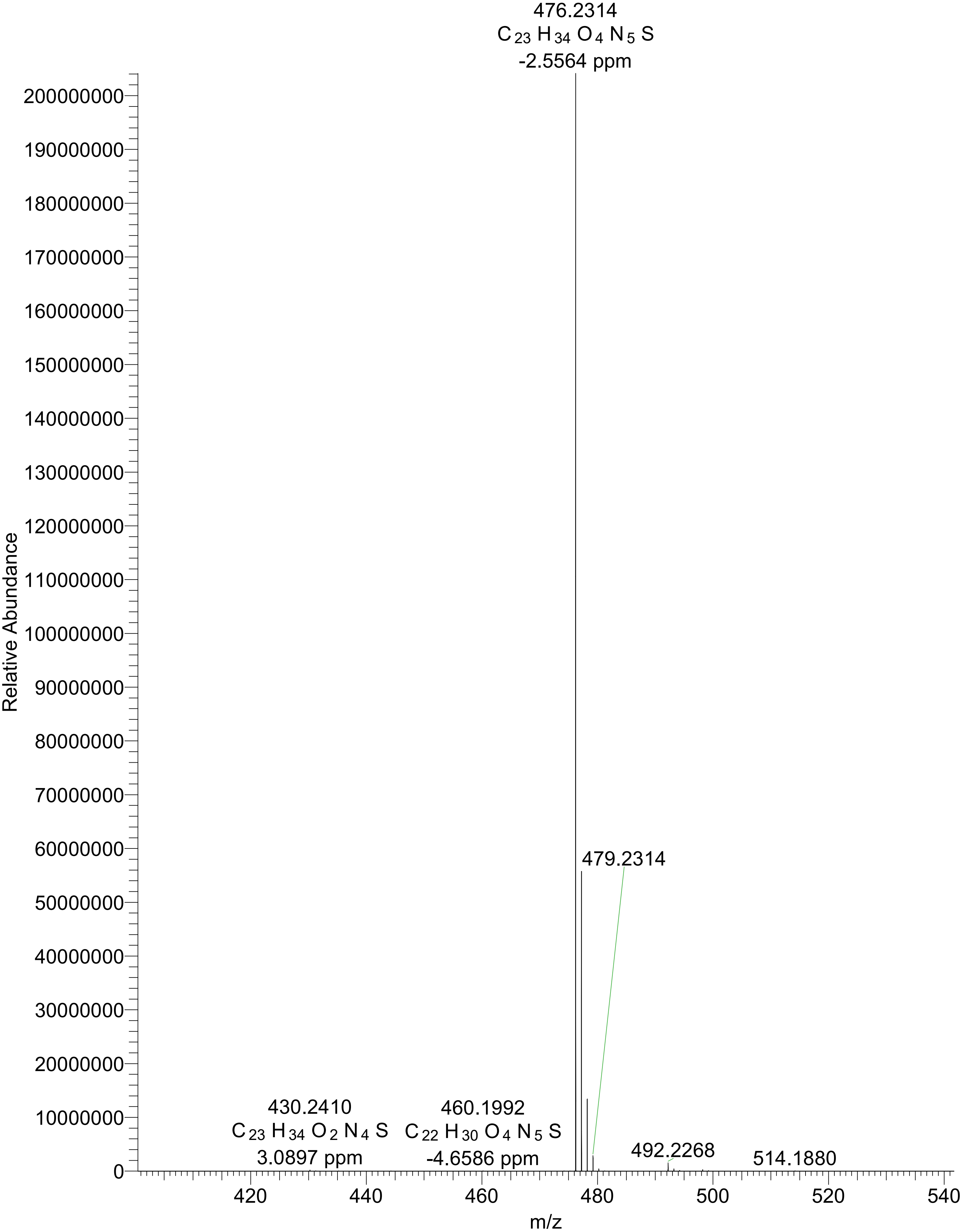

CCC-853-108710-001-017 #491 RT: 2.64 AV: 1 SM: 11G NL: 2.04E8
T: FTMS + p ESI Full ms [400.0000-700.0000]

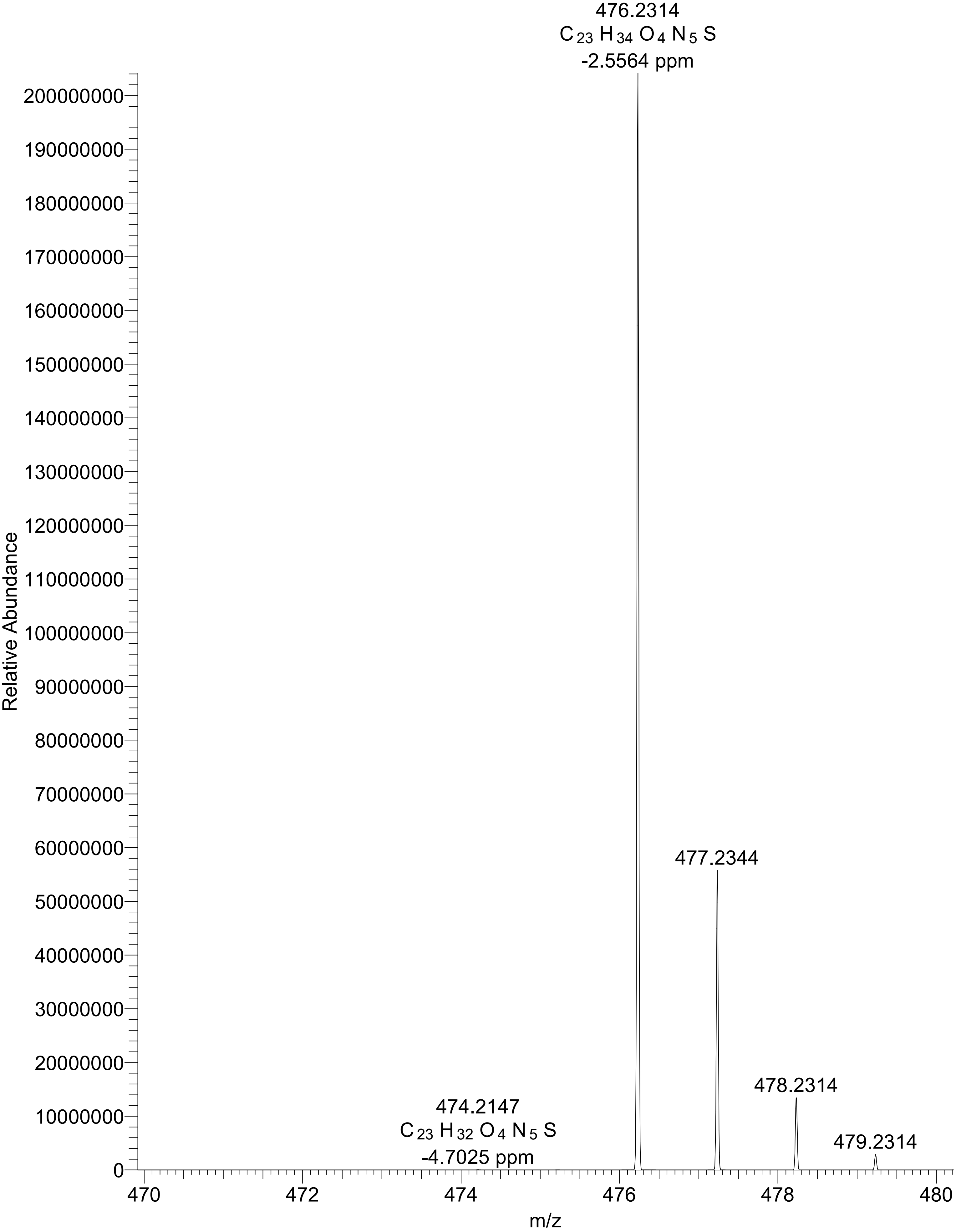
